# Resolving the evolution of the *Medicago sativa* complex and the origin of alfalfa domestication

**DOI:** 10.64898/2026.12.03.771080

**Authors:** Irving Arcia-Ruiz, José Blanco-Pastor, Philippe Barre, Alan Humphries, Bernadette Julier, Marie Pégard

**Affiliations:** INRAE, URP3F, 86600 Lusignan, France; University of Cádiz, IVAGRO, 11510 Puerto Real, Spain; The University of Adelaide, School of Animal and Veterinary Sciences, Roseworthy, SA 5371, Australia

## Abstract

The evolutionary history and domestication of alfalfa, the world’s major forage legume, remain unresolved. Polyploidy and gene flow obscure relationships within the *Medicago sativa* complex. Using genotyping-by-sequencing data from 1,498 accessions, we reconstruct relationships among subspecies and test domestication scenarios. Our results place subsp. *caerulea* as the deepest-branching lineage, closely related to subsp. *sativa*. Wild subsp. *varia* represents a lineage derived from a *caerulea*-related ancestor, from which subsp. *falcata* subsequently diverged. Our results support at least three independent polyploidization events giving rise to subsp. *sativa* and the tetraploid forms of subsp. *varia* and *falcata*. A single domestication origin from a Caucasus–Mediterranean-related wild lineage, followed by geographically structured wild-to-crop gene flow, was strongly supported. Introgression from subsp. *falcata* was detected in East Asian, Scandinavian and North American cultivated germplasm. Together, these findings clarify evolutionary relationships within the *M. sativa* complex and reveal how gene flow shaped alfalfa diversity.

## 1. Introduction

Alfalfa (*Medicago sativa* L.) has fed livestock for more than three millennia ^1^ and today is the world’s most widely cultivated perennial forage legume ^2^. It occupies more than 30 million hectares across temperate regions and contributes to agricultural sustainability through biological nitrogen fixation, soil improvement and nutrient cycling ^2–4^. Yet, its domestication history remains unresolved and is complicated by uncertain evolutionary relationships within the *M. sativa* complex, which comprises cultivated alfalfa and closely related subspecies. Key questions concern the geographic context of domestication, whether it occurred once or repeatedly, and which wild populations contributed to cultivated diversity.

Domestication rarely follows a simple bifurcating process. Genome-scale studies have shown that crop histories represented as simple splits from single wild founders often involved range expansion, recurrent introgression and continued exchange between wild and cultivated populations ^5–8^. These processes may be especially important in perennial outcrossing crops, which can retain substantial genetic variation, experience weak domestication bottlenecks and maintain gene flow with wild relatives ^9–11^. Alfalfa is an outcrossing perennial embedded in a taxonomic complex shaped by extensive morphological variation, polyploidy, hybridization and incomplete reproductive isolation ^12–15^. Recurrent polyploidization and the coexistence of diploid and tetraploid cytotypes further blur signals of diversity, divergence and gene flow ^16,17^.

This complexity is embodied by four main subspecies of the *M. sativa* complex commonly recognized in germplasm collections and breeding: *M. sativa* subsp. *sativa*, subsp. *falcata*, subsp. *caerulea*, and subsp. *varia* (hereafter *sativa*, *falcata*, *caerulea*, and *varia*). Cultivated alfalfa belongs predominantly to tetraploid *sativa*, which has been proposed to derive through autopolyploidization from a diploid *caerulea*-like lineage of Central and Western Asia ^12,18^. *Falcata* extends broadly across Eurasia and is associated with adaptation to cold continental environments ^2^. The evolutionary position of *varia*, however, remains less clear: its intermediate morphology has been interpreted either as evidence of hybridization between *sativa*/*caerulea*- and *falcata*-like lineages or as a consequence of shared ancestral variation ^14,19,20^.

These unresolved relationships also complicate reconstruction of crop origins. Based on the geographic distribution of wild populations, patterns of genetic diversity and historical accounts, the Near East, Transcaucasia and Central Asia have been proposed as major centers of diversification and plausible regions of domestication ^1,21,22^. However, the number of domestication origins remains unresolved. Mitochondrial evidence suggests at least two routes of cultivated alfalfa dispersal and possible contributions from unsampled wild populations ^23^, while nuclear sequence data reveal limited differentiation between cultivated and wild populations ^24^. Any original domestication signal may also have been reshaped by subsequent gene flow through natural contact with wild populations and deliberate incorporation of wild germplasm into breeding programmes ^25,26^.

Chromosome-scale genome assemblies and growing genotyping datasets now enable population-level analyses at previously inaccessible resolution ^27–29^. Population-genomic approaches can reconstruct historical relationships, detect admixture and departures from strictly bifurcating histories, and compare alternative scenarios of divergence, gene flow and hybridization ^30–34^.

These advances allow us to address two interconnected questions: how divergence and gene flow shaped the evolution of the *M. sativa* complex, and whether cultivated alfalfa arose through multiple domestication events or a single domestication followed by gene flow. However, these questions have not been jointly addressed through global genomic sampling of wild and cultivated germplasm combined with explicit demographic model comparisons. Here, we use genotyping-by-sequencing data from 1,498 accessions spanning the *M. sativa* complex to characterize genomic diversity, examine evolutionary relationships among subspecies, assess cultivated–wild affinities, and test alternative scenarios of domestication and wild-to-crop gene flow.

## 2. Results

### Subspecies are genetically differentiated despite gene flow

We initially genotyped 1,813 samples, of which 1,625 passed quality filtering, yielding 1,586 unique accessions after merging technical replicates. Genome-wide variation broadly supported the recognized subspecies of the *M. sativa* complex, although concordance with passport taxonomy differed markedly among them. Using passport subspecies as predefined groups in a Discriminant Analysis of Principal Components (DAPC), genetic assignments agreed with passport classifications for 95.2% of *sativa*, 78.5% of *caerulea*, 59.5% of *falcata* and 20.4% of *varia* accessions (Extended Data Fig. 1; Supplementary Table 1). Among passport-assigned *varia* accessions, 35.4% were reassigned to *sativa*, 12.4% to *falcata* and 29.2% were ambiguous. After excluding 88 ambiguous accessions, 1,498 accessions were retained for downstream analyses, comprising 1,334 *sativa*, 68 *falcata*, 65 *caerulea* and 31 *varia*.

**Extended Data Fig. 1.**
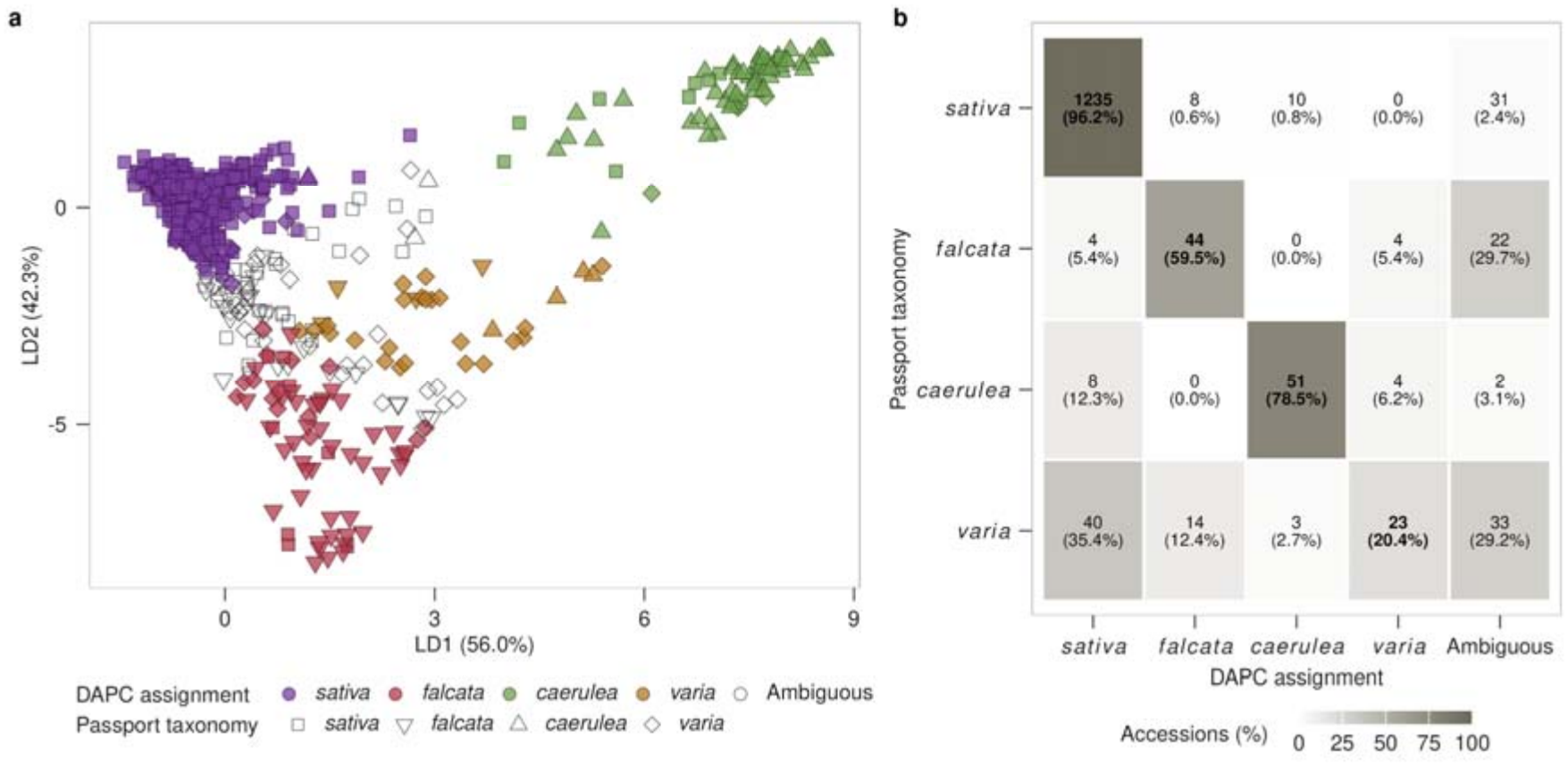
Concordance between passport-based subspecies designations and genome-wide genetic structure across the Medicago sativa complex. *a*, Discriminant analysis of principal components (DAPC) showing accessions along the first two linear discriminants. Point color indicates DAPC-based subspecies assignment and point shape indicates passport-based taxonomy. *b*, Concordance matrix comparing passport-based taxonomy and DAPC assignment. Each cell shows the number of accessions and the percentage within the corresponding passport-designated subspecies. Cells in which passport taxonomy and DAPC assignment match indicate concordant classifications, whereas mismatched assignments indicate discrepancies between passport-based and DAPC classifications. In both panels, we classified as ambiguous those accessions with a maximum membership probability <0.90.

Wild accessions of the four subspecies showed broad but partially overlapping geographic distributions (Fig. 1a), accompanied by contrasting patterns of genomic differentiation (Fig. 1b,c). The first principal component (PC1; 33.5% of the variance) separated *sativa* and *caerulea* from *falcata*, with *varia* occupying intermediate positions. PC2 (7.6%) further separated *caerulea* from *sativa* and *falcata*. Within *falcata* and *varia*, diploid and tetraploid accessions largely overlapped, suggesting that ploidy did not dominate the major axes of variation (Supplementary Fig. 1). Genetic differentiation was strongest between *falcata* and *caerulea* (*F_ST_* = 0.165) and between *falcata* and *sativa* (*F_ST_* = 0.141), whereas it was weak between *sativa* and *caerulea* (*F_ST_* = 0.039) and between *falcata* and *varia* (*F_ST_* = 0.035).

**Fig. 1.**
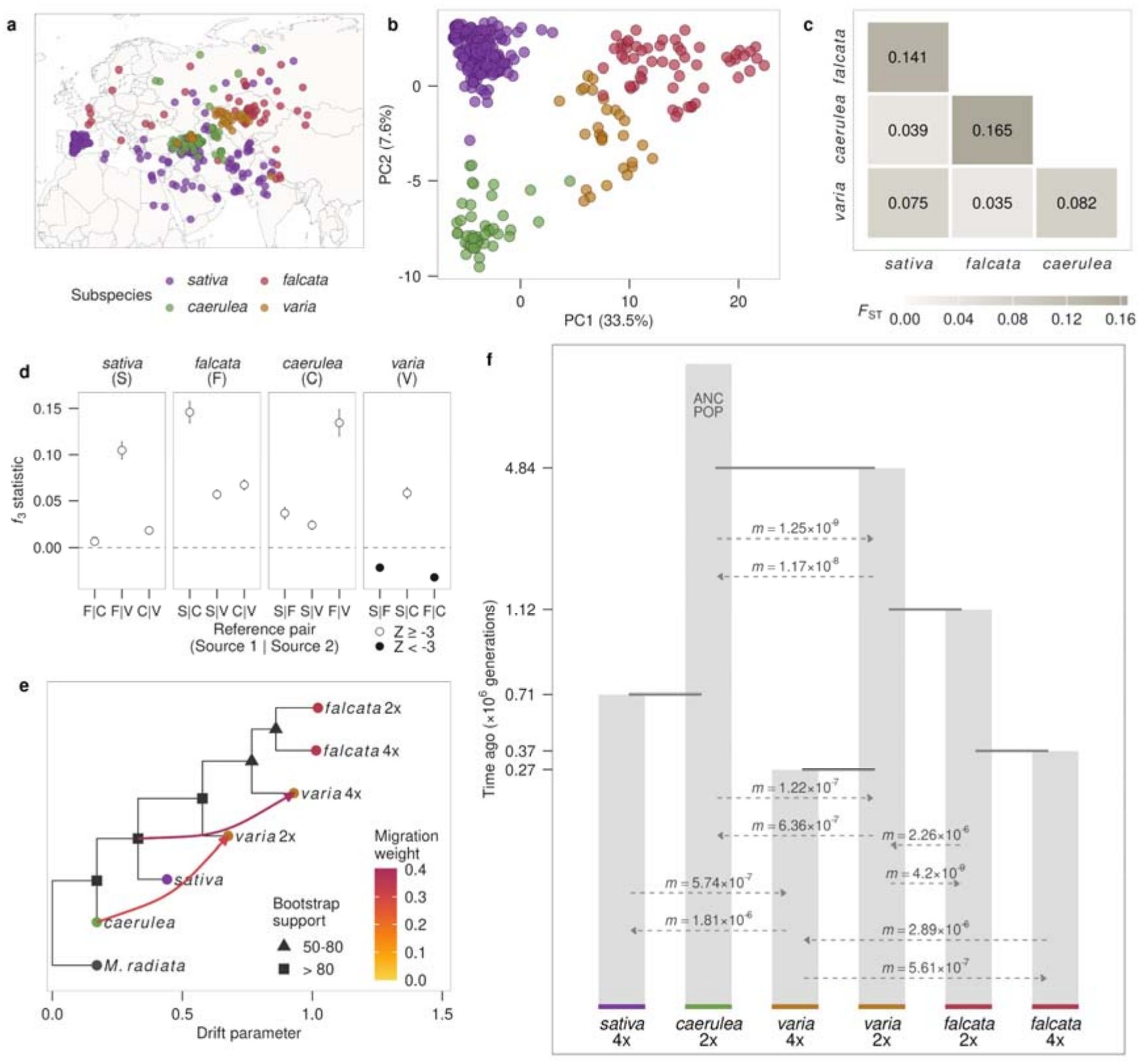
Genomic relationships, admixture and demographic history across the Medicago sativa complex. *a*, Geographic distribution of wild *sativa*, *falcata*, *caerulea* and *varia* accessions. Available collection coordinates were retained where possible; accessions lacking precise coordinates were placed schematically within their reported country. *b*, Principal component analysis (PCA) of wild accessions. Each point represents an accession with colors indicating subspecies as defined in *a*. *c,* Pairwise *F_ST_* estimates among subspecies. Darker shading indicates greater genomic differentiation. *d*, Admixture *f_3_* statistics among subspecies. Points represent admixture *f₃* estimates, and vertical bars indicate ±3 block-jackknife standard errors; the dashed horizontal line marks zero. Filled points indicate significant negative values (Z < −3). Target subspecies are shown in facets; reference pairs are abbreviated as S, *sativa*; F, *falcata*; C, *caerulea*; and V, *varia*. *e*, Population graph inferred from allele-frequency covariance rooted with *Medicago radiata*, showing relationships among subspecies and two migration edges. Branch lengths represent genetic drift and were cube-root transformed for visualization. Node symbols indicate bootstrap support classes (50–80% and >80%) from 1,000 replicates. Arrow direction indicates the inferred direction of gene flow, and color intensity represents migration weight. *f*, Schematic representation of the best-supported demographic model for the *M. sativa* complex (model 15 of Extended Data Fig. 2). Grey boxes represent population lineages through time, colored horizontal bars identify extant lineages by subspecies, and solid horizontal connections denote lineage-merging events in the backward-time model. Dashed arrows indicate continuous migration, with labels showing estimated per-generation migration rates (*m*). Time estimates are shown in millions of generations before present. Vertical spacing between events is schematic and does not represent elapsed time proportionally. In *e* and *f*, diploid and tetraploid cytotypes of *falcata* and *varia* were treated as separate lineages to account for potential differences in their evolutionary histories.

These patterns were accompanied by evidence of reticulation among subspecies. Only *varia* showed evidence of admixture between two subspecies, either *falcata* and *caerulea* (*f_3_* = −0.032, Z = −31.1) or *sativa* and *falcata* (*f_3_* = −0.022, Z = −23.9) (Fig. 1d; Supplementary Table 2). A population graph inferred from allele-frequency covariance placed *caerulea* as the deepest ingroup lineage, followed by *sativa*, diploid and tetraploid *varia*, and the *falcata* clade (Fig. 1e; Supplementary Fig. 2). Two migration edges indicated additional gene flow from a *caerulea*-related lineage into diploid *varia* and from an ancestral *sativa*-related lineage into tetraploid *varia* (migration weights = 0.309 and 0.403, respectively).

To resolve the evolutionary history underlying this differentiation and reticulation, we compared 16 demographic models combining four alternative subspecies relationships with four gene-flow regimes: none, ancestral, recent, or both (Extended Data Fig. 2; Supplementary Fig. 3). The best-supported model (model 15) placed *varia* and *falcata* within a shared ancestral lineage and included both ancestral and recent gene flow among subspecies (ΔAIC to the next-best model = 554.3; Fig. 1f; Supplementary Figs. 4 and 5; Supplementary Table 3). Ancestral gene flow involved the *caerulea*-related and *varia*/*falcata*-related lineages, whereas recent gene flow involved extant *varia* and the other subspecies. The lineage leading to diploid *falcata* diverged from the ancestral lineage of diploid *varia* approximately 1.12 million generations ago (95% CI, 1.01–1.18 million generations). By contrast, the deepest divergence was poorly constrained and approached the upper parameter bound of 5 million generations. Full parameter estimates are provided in Supplementary Table 4.

**Extended Data Fig. 2.**
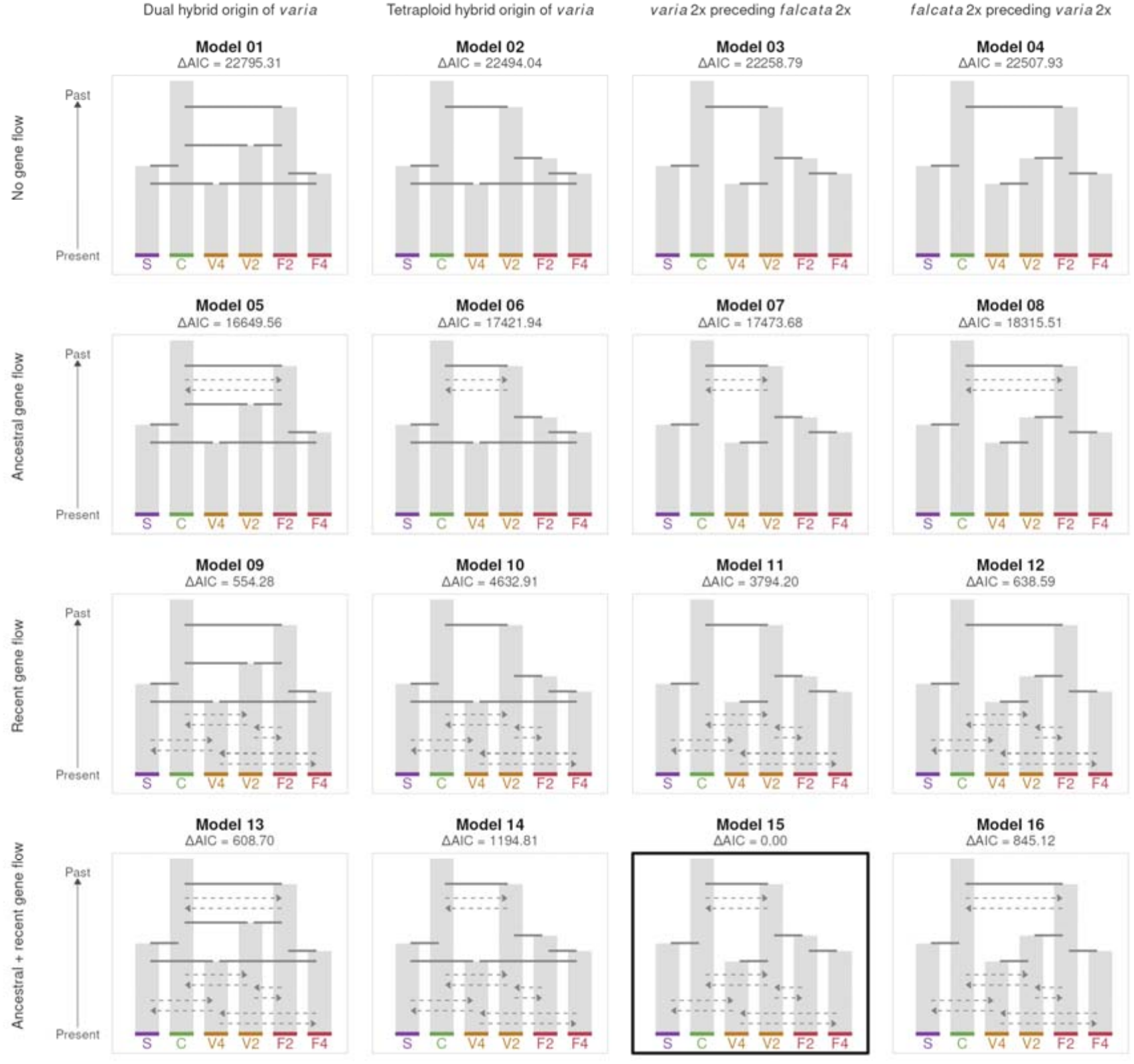
Alternative demographic models evaluated for the Medicago sativa complex. Demographic models combined four alternative evolutionary scenarios (columns) with four gene-flow regimes (rows): no gene flow, ancestral gene flow, recent gene flow, and both ancestral and recent gene flow. The evolutionary scenarios included a dual hybrid origin of diploid and tetraploid *varia*, a hybrid origin restricted to tetraploid *varia*, and two non-hybrid scenarios in which *varia* and *falcata* shared a common ancestral lineage. The latter two scenarios differed in the order of divergence, with diploid *varia* diverging before diploid *falcata* in one scenario and the reverse order in the other. Grey boxes represent population lineages through time, solid grey connections denote lineage-merging or hybrid-origin events, and dashed arrows indicate gene flow. Colored basal segments identify extant taxa. C, *caerulea*; S, *sativa*; V2 and V4, diploid and tetraploid *varia*, respectively; F2 and F4, diploid and tetraploid *falcata*, respectively. Schematics emphasize branching relationships and the presence and timing of gene flow; full model parameterization is shown in Supplementary Fig. 3.

### Genetic structure reveals geographic clusters

Clustering within subspecies resolved 21 geographically structured genetic clusters (Fig. 2a,b; Extended Data Fig. 3; Supplementary Fig. 6; Supplementary Table 5). Cultivated *sativa* comprised eight clusters: Scandinavia (SCAND), Western and Central Europe (WCEUR), Southern and Eastern Europe (SEEUR), Central Asia and Near East (CANEA), East Asia (EASIA), North America (NAMER), South Asia and Middle East (SAMEA) and South America (SAMER). Wild *sativa* resolved into four clusters: Caucasus and Mediterranean Basin (CAUME), Irano-Turanian Region (IRTUR), South Asia and Arabian Peninsula (SAARA) and Spain (SPAIN). Four additional clusters were identified within *falcata*, two within *caerulea* and three within *varia*.

**Fig. 2.**
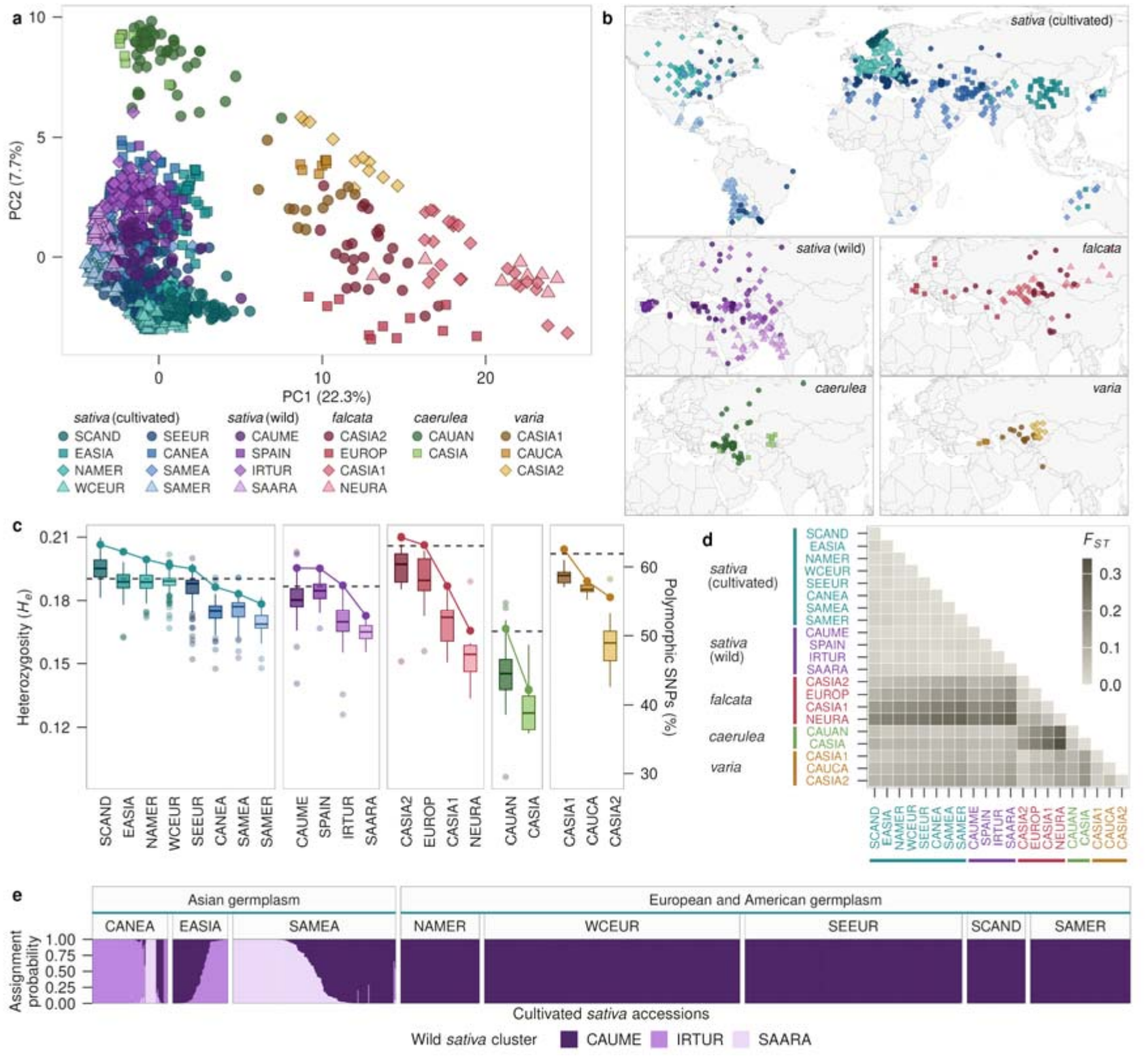
Global diversity, geographic distribution and genetic structure across the Medicago sativa complex. *a*, Principal component analysis (PCA) of all accessions. Each point represents one accession; colors and symbols denote the genetic clusters identified within cultivated *sativa*, wild *sativa*, *falcata*, *caerulea* and *varia*. *b*, Geographic distribution of accessions by genetic cluster and country of origin. Available collection coordinates were retained where possible; accessions lacking precise coordinates were placed schematically within their reported country. Colors and symbols are as in *a*. *c*, Distribution of expected heterozygosity (*H*) per accession across genetic clusters. Dashed horizontal lines indicate subspecies-level *H* estimated from aggregated allele frequencies. Connected points show the percentage of polymorphic SNPs per cluster (right axis). *d*, Pairwise *F_ST_* estimates among genetic clusters. Darker shading indicates greater genetic differentiation. *e*, Genetic affinity of cultivated accessions to the four wild *sativa* genetic clusters. Each vertical bar represents one cultivated accession and is partitioned according to its DAPC-estimated membership probabilities in the four wild clusters. Accessions are grouped by cultivated cluster. SPAIN is omitted from the legend because of its negligible membership probabilities across cultivated accessions. Cluster abbreviations are as follows. Cultivated *sativa*: SCAND, Scandinavia; EASIA, East Asia; NAMER, North America; WCEUR, Western and Central Europe; SEEUR, Southern and Eastern Europe; CANEA, Central Asia and Near East; SAMEA, South Asia and Middle East; SAMER, South America. Wild *sativa*: CAUME, Caucasus and Mediterranean Basin; SPAIN, Spain; IRTUR, Irano-Turanian Region; SAARA, South Asia and Arabian Peninsula. *Falcata*: CASIA2, Central Asia II; EUROP, Europe; CASIA1, Central Asia I; NEURA, Northern Eurasia. *Caerulea*: CAUAN, Caucasus and Anatolia; CASIA, Central Asia. *Varia*: CASIA1, Central Asia I; CAUCA, Caucasus; CASIA2, Central Asia II.

**Extended Data Fig. 3.**
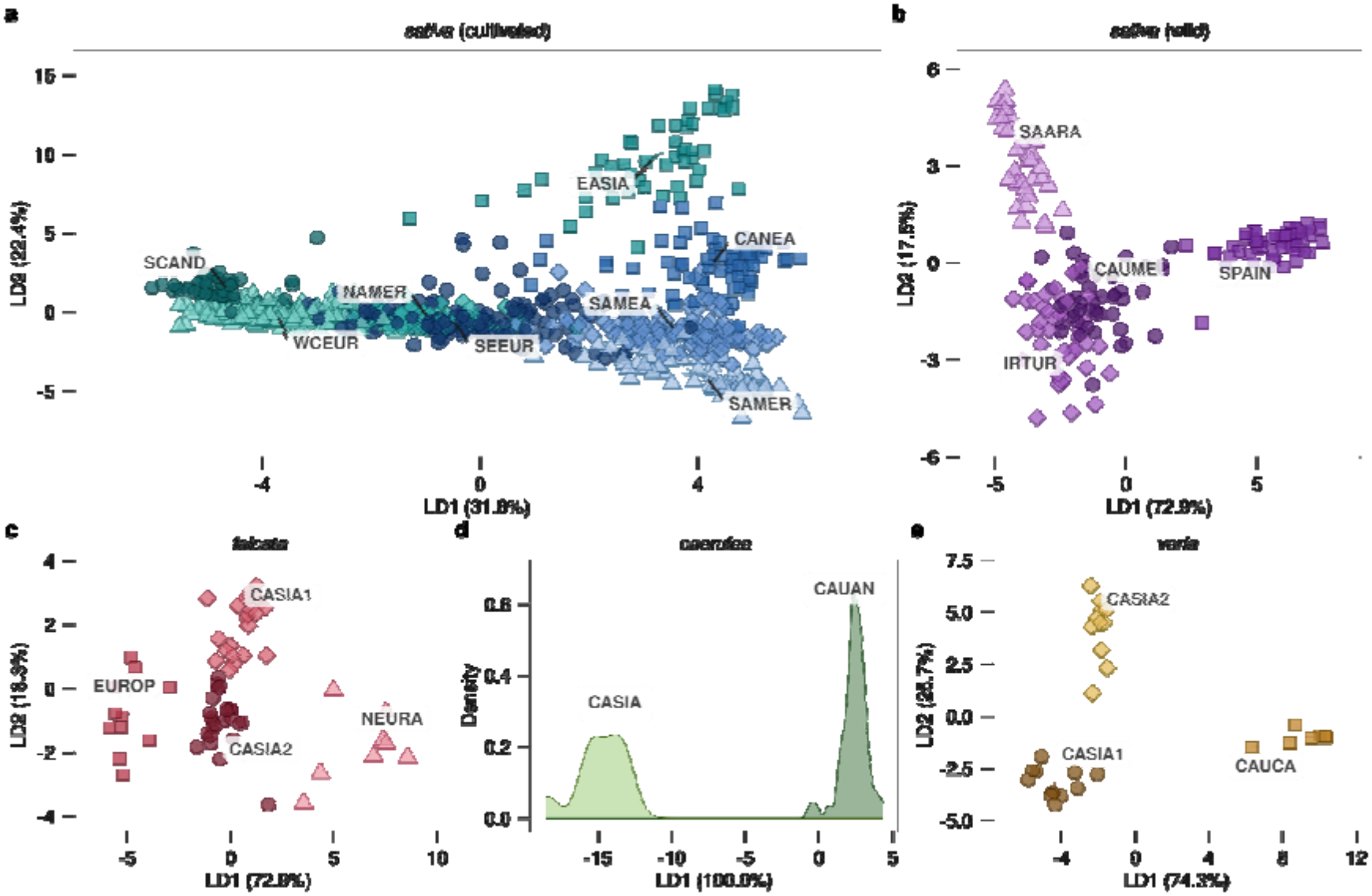
Genetic structure across the Medicago sativa complex. *a*, DAPC of cultivated *sativa*. *b*, DAPC of wild *sativa*. *c*, DAPC of *falcata*. *d*, Distribution of *caerulea* accessions along the linear discriminant; only one discriminant is available because two genetic clusters were identified. *e*, DAPC of *varia*. In panels *a*–*c* and *e*, points represent accessions, colors and shapes denote genetic clusters. In *d*, colors denote the two *caerulea* genetic clusters. Cluster abbreviations are as follows. Cultivated *sativa*: SCAND, Scandinavia; EASIA, East Asia; NAMER, North America; WCEUR, Western and Central Europe; SEEUR, Southern and Eastern Europe; CANEA, Central Asia and Near East; SAMEA, South Asia and Middle East; SAMER, South America. Wild *sativa*: CAUME, Caucasus and Mediterranean Basin; SPAIN, Spain; IRTUR, Irano-Turanian Region; SAARA, South Asia and Arabian Peninsula. *Falcata*: CASIA2, Central Asia II; EUROP, Europe; CASIA1, Central Asia I; NEURA, Northern Eurasia. *Caerulea*: CAUAN, Caucasus and Anatolia; CASIA, Central Asia. *Varia*: CASIA1, Central Asia I; CAUCA, Caucasus; CASIA2, Central Asia II.

Genetic diversity and differentiation varied among regional clusters (Fig. 2c,d; Extended Data Table 1; Supplementary Table 6). *Caerulea* clusters showed consistently low diversity, whereas *falcata* and *varia* clusters were more heterogeneous, spanning relatively high and low *H_e_* values. Within *sativa*, cultivated accessions showed slightly higher genetic diversity than wild accessions (*H_e_* = 0.190 vs. 0.187), with the highest *H_e_* values observed in SCAND (*H_e_* = 0.201), EASIA (*H_e_* = 0.194), and NAMER (*H_e_*= 0.194) among cultivated clusters, and in CAUME (*H_e_* = 0.191) among wild clusters. Differentiation among clusters within cultivated *sativa* (*F_ST_* = 0.004–0.031) and wild *sativa* (*F_ST_* = 0.009–0.027) was lower than among clusters within *falcata* (*F_ST_* = 0.034–0.113), *varia* (*F_ST_* = 0.038– 0.067) and *caerulea* (*F_ST_* = 0.054).

### Wild and cultivated sativa are weakly differentiated but show contrasting regional affinities

Wild and cultivated *sativa* were minimally differentiated overall (*F_ST_* = 0.005), and differentiation between cultivated and wild clusters remained low (*F_ST_* = 0.002–0.037). Despite this limited differentiation, cultivated accessions showed contrasting geographic affinities to the four wild *sativa* clusters (Fig. 2e; Supplementary Table 7). Projection of cultivated accessions onto the DAPC space defined by the four wild clusters (CAUME, IRTUR, SAARA and SPAIN) indicated near-exclusive affinity to CAUME in the European and American cultivated clusters, with mean estimated membership probabilities approaching 100%. By contrast, EASIA showed nearly balanced affinities to CAUME (53%) and IRTUR (47%), whereas SAMEA showed similarly strong affinities to SAARA (50%) and CAUME (49%). CANEA showed predominant affinity to IRTUR (70%), with weaker affinities to SAARA (14%) and CAUME (10%). No substantial affinity to SPAIN was detected among cultivated accessions.

**Extended Data Table 1.** Genetic diversity estimates across the Medicago sativa complex.

| **Subspecies** | **Status** | **Cluster** | **n** | ***H*ₑ (pooled)** | **Mean *H*ₑ** | ***H*ₑ s.d.** | **Polymorphic loci (%)** |
|---|---|---|---|---|---|---|---|
| *sativa* | All | **Overall** | 1334 | **0.190** | **0.182** | **0.010** | **59.7** |
| *sativa* | Cultivated | **Overall** | 1119 | **0.190** | **0.183** | **0.009** | **59.8** |
|  |  | SCAND | 55 | 0.201 | 0.195 | 0.005 | 63.2 |
|  |  | EASIA | 52 | 0.194 | 0.188 | 0.007 | 62.2 |
|  |  | NAMER | 74 | 0.194 | 0.188 | 0.005 | 61.1 |
|  |  | WCEUR | 240 | 0.193 | 0.189 | 0.004 | 60.2 |
|  |  | SEEUR | 204 | 0.191 | 0.186 | 0.007 | 59.7 |
|  |  | CANEA | 71 | 0.182 | 0.174 | 0.007 | 57.1 |
|  |  | SAMEA | 153 | 0.181 | 0.175 | 0.006 | 56.1 |
|  |  | SAMER | 94 | 0.175 | 0.169 | 0.005 | 54.6 |
| *sativa* | Wild | **Overall** | 215 | **0.187** | **0.176** | **0.011** | **58.7** |
|  |  | CAUME | 40 | 0.191 | 0.180 | 0.010 | 59.8 |
|  |  | SPAIN | 54 | 0.188 | 0.184 | 0.005 | 59.8 |
|  |  | IRTUR | 36 | 0.182 | 0.169 | 0.012 | 57.3 |
|  |  | SAARA | 34 | 0.173 | 0.165 | 0.004 | 52.9 |
| *falcata* |  | **Overall** | 68 | **0.206** | **0.183** | **0.018** | **62.5** |
|  |  | CASIA2 | 20 | 0.210 | 0.195 | 0.012 | 64.3 |
|  |  | EUROP | 11 | 0.208 | 0.189 | 0.015 | 63.2 |
|  |  | CASIA1 | 17 | 0.190 | 0.169 | 0.010 | 57.2 |
|  |  | NEURA | 7 | 0.169 | 0.155 | 0.018 | 50.7 |
| *caerulea* |  | **Overall** | 65 | **0.165** | **0.143** | **0.014** | **50.7** |
|  |  | CAUAN | 56 | 0.166 | 0.145 | 0.013 | 51.0 |
|  |  | CASIA | 9 | 0.145 | 0.130 | 0.013 | 42.2 |
| *varia* |  | **Overall** | 31 | **0.202** | **0.179** | **0.017** | **61.2** |
|  |  | CASIA1 | 12 | 0.204 | 0.192 | 0.004 | 62.6 |
|  |  | CAUCA | 8 | 0.192 | 0.186 | 0.003 | 57.9 |
|  |  | CASIA2 | 11 | 0.188 | 0.160 | 0.014 | 55.6 |

n, number of accessions; *H*ₑ (pooled), expected heterozygosity estimated from read counts aggregated across accessions within each group; Mean *H*ₑ, mean accession-level expected heterozygosity; *H*ₑ s.d., standard deviation of accession-level *H*ₑ; Polymorphic loci (%), percentage of SNPs with allele frequencies between 0.05 and 0.95. Overall estimates include all accessions retained within each group, whereas cluster-level estimates include only accessions with a DAPC membership probability ≥ 0.95. Cluster abbreviations are as in **Fig. 2**.

### Cultivated alfalfa traces to a single origin followed by regional gene flow

To determine whether the contrasting regional affinities reflected independent domestication events from different wild populations or a single domestication origin followed by subsequent wild-to-crop gene flow, we first reconstructed relationships among the four wild *sativa* clusters. We compared nine demographic models differing in the order and nesting of divergence events, including alternatives placing either CAUME or IRTUR in the deepest-branching position (Supplementary Fig. 7). These alternatives were motivated by historical hypotheses emphasizing the Caucasus, Anatolia and western–central Asia as important regions in the early history of alfalfa ^1,21,35^. Model comparison strongly supported CAUME as the deepest-branching sampled extant lineage (Supplementary Figs. 8 and 9; Supplementary Table 8). In the selected topology, IRTUR diverged first from the CAUME-related backbone, followed by SPAIN, whereas SAARA diverged more recently from the IRTUR-related lineage (Extended Data Fig. 4).

**Extended Data Fig. 4.**
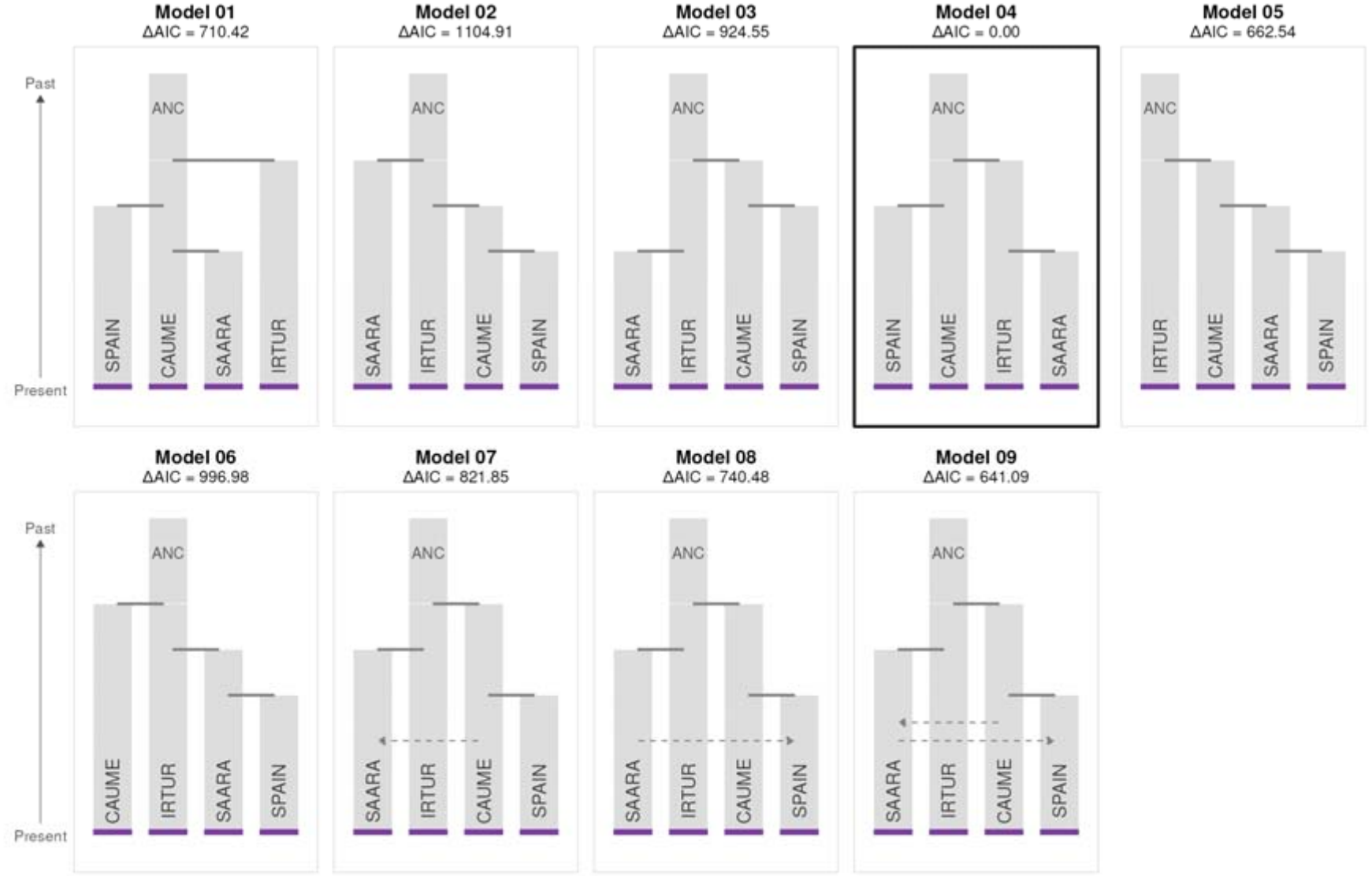
Alternative demographic models tested for wild sativa. Schematic representation of the nine demographic models compared among the four wild *sativa* clusters. Boxes represent extant and ancestral lineages, horizontal connections indicate divergence events, and dashed arrows indicate gene-flow events. Schematics emphasize branching relationships and the presence and direction of gene flow; full model parameterization is shown in Supplementary Fig. 7. ΔAIC values are shown for each model relative to the best-supported model, which is highlighted by a black outline. Cluster abbreviations are as in Fig. 2.

Using this wild-lineage topology as the demographic backbone, we compared models representing one, two or three origins of cultivated alfalfa (Fig. 3a, Supplementary Fig. 10). Cultivated diversity was represented by EASIA, CANEA, SAMEA and EURAM, the latter combining European and American clusters based on their shared CAUME affinity (Fig. 2e). A single origin followed by regionally structured gene flow was favored over the two- and three-origin alternatives (ΔAIC = 216 and 1,448, respectively; Fig. 3b; Supplementary Fig. 11; Supplementary Table 9).

**Fig. 3.**
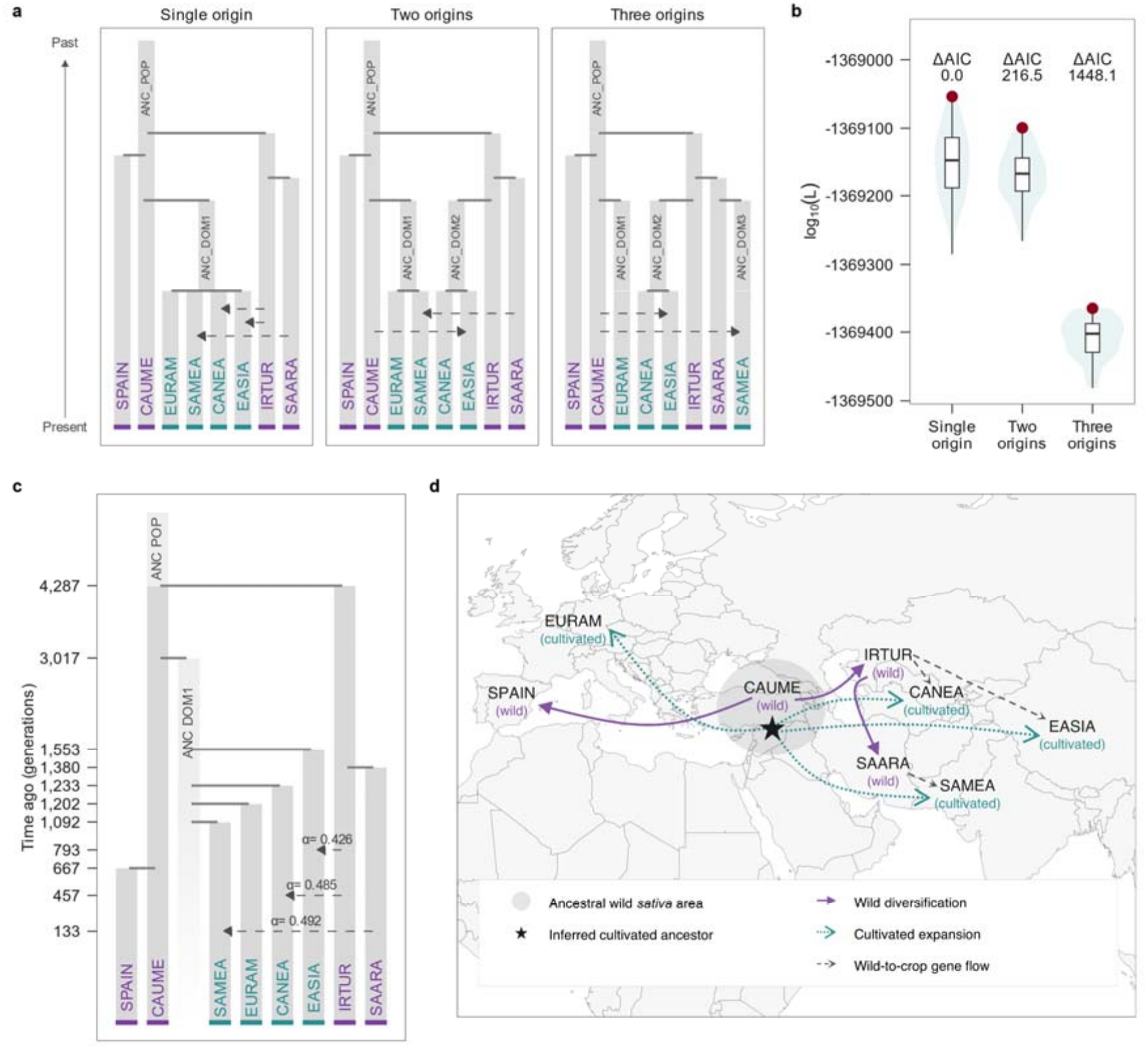
Demographic model comparison and inferred origin of cultivated sativa. *a*, Schematic representation of the three alternative demographic scenarios evaluated: single-, two-, and three-origin models for cultivated *sativa*. Boxes represent lineages through time, horizontal connections denote divergence events and dashed arrows indicate pulse-admixture events included in each model. Wild and cultivated cluster labels are shown in purple and turquoise, respectively. Schematics emphasize branching relationships and the presence and direction of gene flow; full model parameterization is described in Supplementary Fig. 10. *b*, Distribution of composite log-likelihoods across 50 independent optimization runs for each demographic model. Points represent individual runs; box plots summarize their distributions and red points indicate the best-fitting run for each model. ΔAIC values are shown above each model. *c*, Schematic representation and key parameter estimates for the best-supported single-origin model. Boxes represent population lineages, with ANC POP denoting the ancestral wild *sativa* population and ANC DOM1 the ancestral cultivated lineage. Event times are expressed in generations; vertical spacing between events is schematic and does not represent elapsed time proportionally. Dashed arrows indicate inferred pulse-admixture events, with arrowheads indicating the direction of gene flow and admixture proportions (α) shown alongside the arrows. All parameter estimates and 95% confidence intervals are provided in Supplementary Table 10. *d*, Geographic representation of the wild and cultivated *sativa* groups included in the best-supported demographic model. Cluster labels are positioned according to their broad geographic origin and provide a schematic spatial context for the inferred demographic history shown in *c*. Arrows represent schematic geographic relationships inferred under the best-supported model and are not intended to indicate exact historical dispersal routes. Cluster abbreviations are as in Fig. 2, except EURAM, which denotes the composite European–American group combining SCAND, WCEUR, SEEUR, NAMER and SAMER.

Under the best-supported model, all four cultivated groups descended from a single cultivated ancestor related to CAUME. Subsequent differentiation involved gene flow from an IRTUR-related lineage into CANEA and EASIA and from a SAARA-related lineage into SAMEA (Fig. 3c,d). The cultivated ancestor diverged from the CAUME-related wild backbone 3,017 generations ago (95% CI, 2,687–3,222) according to the fitted model. Regional gene flow contributed admixture proportions of 0.426 into EASIA, 0.485 into CANEA and 0.492 into SAMEA, with the corresponding events estimated at approximately 793, 457 and 133 generations ago, respectively. Full parameter estimates are provided in Supplementary Table 10.

### Gene flow across the complex shaped cultivated germplasm

Beyond the regional gene flow inferred within *sativa*, a population graph based on allele-frequency covariance identified five migration edges among the 21 genetic clusters (Fig. 4a,b; Supplementary Fig. 12). The strongest edge connected CASIA2 of *falcata* to the ancestral branch of cultivated EASIA (migration weight = 0.409), whereas another edge connected an internal *falcata* branch to cultivated SCAND (weight = 0.163). The remaining three edges indicated gene flow from *falcata* and *caerulea* into different *varia* clusters. Further evidence of admixture was found in the cultivated clusters EASIA (*f_3_* = −0.013, Z = −19.87), SCAND (*f_3_* = −0.014, Z = −15.86) and NAMER (*f_3_* = −0.004, Z = −5.07), using *sativa* and *falcata* as references (Fig. 4c; Supplementary Table 2).

**Fig. 4.**
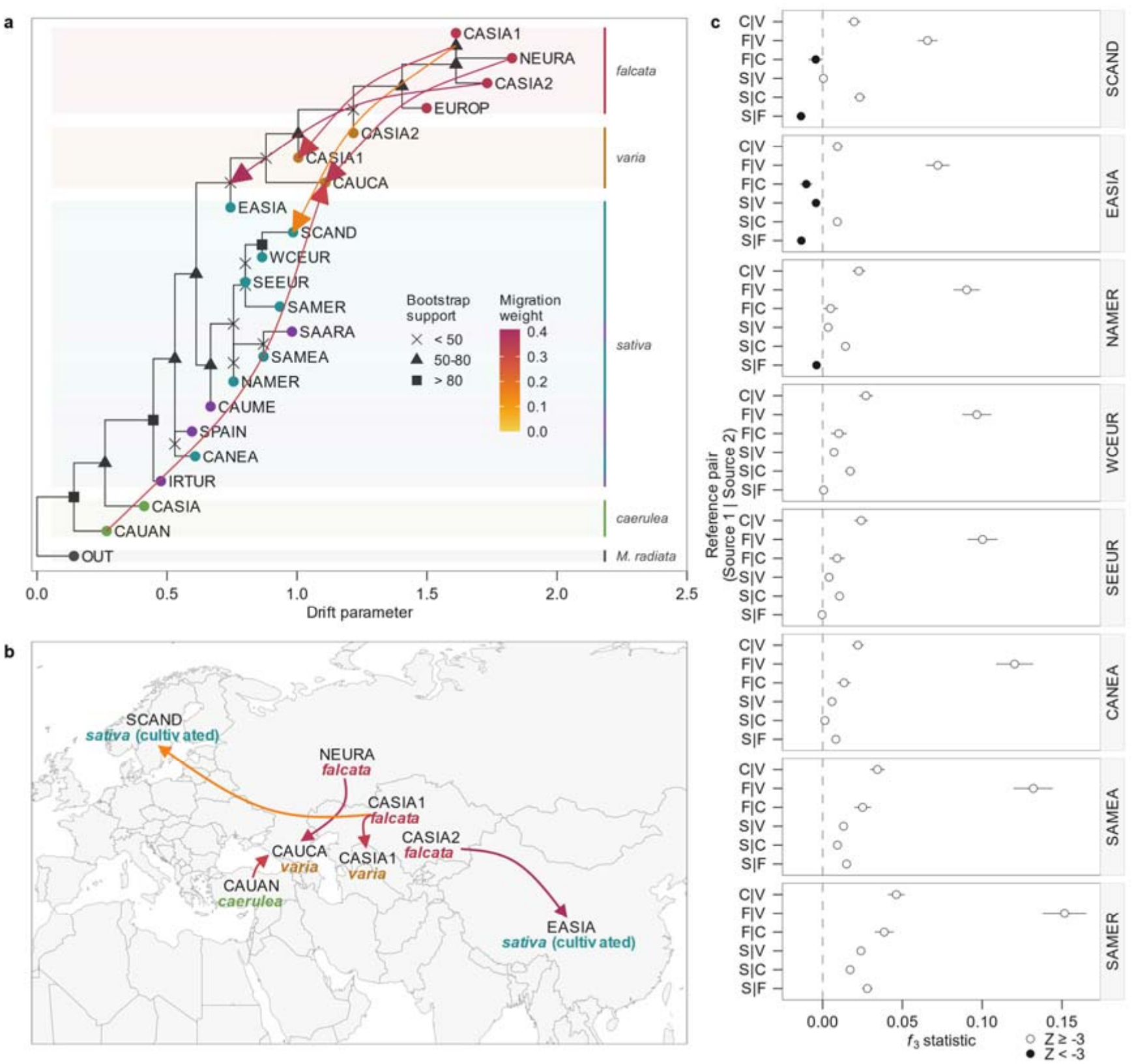
Relationships, migration and admixture across the Medicago sativa complex. *a*, Population graph inferred from allele-frequency covariance rooted with *Medicago radiata*, showing relationships among 21 DAPC-defined clusters and five migration edges. Branch lengths represent genetic drift and were cube-root transformed for visualization. Node symbols indicate bootstrap support classes (<50%, 50–80% and >80%) from 1,000 replicates. Arrow direction indicates the inferred direction of gene flow, and color intensity represents migration weight. *b*, Geographic representation of the five migration edges inferred. Cluster labels are positioned according to their broad geographic origin. Arrows indicate the inferred direction of gene flow, with color intensity representing migration weight on the same scale as in *a*. Arrows are schematic and are not intended to represent exact historical dispersal routes. For visualization, migration edges involving internal nodes are represented using the positions of the corresponding descendant clusters. *c*, Admixture *f_3_* statistics for cultivated clusters using pairs of wild subspecies as references. Points represent admixture *f₃* estimates, and horizontal bars indicate ±3 block-jackknife standard errors; the dashed vertical line marks zero. Filled points indicate significantly negative values (Z < −3). Cultivated clusters are shown in facets; reference pairs are abbreviated as S, *sativa*; F, *falcata*; C, *caerulea*; and V, *varia*. Cluster abbreviations are as in Fig. 2.

## 3. Discussion (1051)

Our results support an evolutionary history shaped by lineage divergence, polyploidization and gene flow. *Caerulea* represents the earliest-diverging lineage within the *Medicago sativa* complex. Rather than supporting a recent hybrid origin of wild *varia*, our results suggest that it represents a lineage derived from a *caerulea*-related ancestor, from which *falcata* subsequently diverged. Ancestral and recent gene flow further shaped the genetic composition of *varia*. Our findings are also consistent with at least three independent polyploidization events giving rise to tetraploid *sativa*, *varia* and *falcata*. Tetraploid *sativa* appears to have arisen from a *caerulea*-related ancestor, whereas the domestication of cultivated alfalfa is best explained by a single origin from a Caucasus– Mediterranean-related wild lineage.

Genome-wide structure broadly recovered the recognized subspecies, but differentiation and concordance with passport taxonomy varied markedly, reconciling studies emphasizing differentiation among major subspecies ^19,36^ with reports of weak separation between *sativa* and *caerulea* ^37^ or between *sativa* and *varia* ^38^. Continuous morphological variation has long complicated taxonomy ^15,21,39^, and our results show uneven concordance: high for *sativa*, moderate for *caerulea* and *falcata*, and low for *varia*. Although some mismatches may reflect incomplete records or misclassification, these factors alone are unlikely to explain these differences. Gene flow, potentially including natural backcrossing with other subspecies, may partly explain the weak genetic– taxonomic concordance of *varia*.

The intermediate morphology of *varia* has long prompted interpretations involving hybridization between *sativa* or *caerulea* and *falcata* lineages ^19,40^. Our results instead support an early-diverging lineage of wild *varia* derived from a *caerulea*-related ancestor. This finding challenges the long-standing interpretation of *varia* as a taxon of hybrid origin, in line with previous studies questioning hybrid-origin hypotheses based on morphological intermediacy in other plant taxa ^41,42^. However, this evolutionary scenario does not preclude subsequent hybridization. Indeed, our results indicate that both ancestral and recent gene flow have shaped the genetic composition of *varia*. Breeding-derived materials classified as *varia* may nevertheless have different histories, potentially involving more recent *sativa* × *falcata* crosses, a possibility not explicitly tested in this study.

Wild *sativa* showed geographic structure, with CAUME occupying the deepest-branching position among sampled populations and retaining relatively high diversity, pointing to the Caucasus–Mediterranean region as an important area of early diversification ^1,21,35^. Cultivated accessions from Europe and the Americas showed the strongest affinity to CAUME, whereas some Asian accessions showed stronger or mixed affinities to IRTUR and SAARA, raising the possibility of multiple domestication origins. However, demographic modelling supported a single CAUME-related cultivated ancestor followed by geographically structured gene flow involving IRTUR- and SAARA-related lineages. These affinities may therefore reflect secondary contact rather than independent domestication events, consistent with mitochondrial evidence for wild contributions beyond the presumed domestication area ^23^ and crop–wild gene flow where wild and cultivated alfalfa co-occur^26,43^.

Assuming three years per generation, cultivated-lineage divergence at 3,017 generations corresponds to approximately 9,050 years ago and may approximate domestication onset, whereas regional gene flow at 133–793 generations corresponds to approximately 400–2,380 years ago. These later events followed the rise of widespread horse-based mobility across Eurasia ^44^, and historical associations between alfalfa and horse feeding ^45^ suggest that human-mediated dispersal may have facilitated crop–wild contact. These estimates provide a temporal framework for understanding the timing of domestication and subsequent genetic exchange, while remaining sensitive to model assumptions, population structure, gene flow and the assumed generation interval ^46,47^.

This history may also help explain the high genomic diversity of cultivated alfalfa. Wild and cultivated *sativa* were weakly differentiated and showed comparable levels of genome-wide genetic diversity, contrasting with diversity losses often reported in highly selfing annual crops ^6,7^. A previous analysis based on two nuclear loci assumed to be neutral reported lower diversity in cultivated than in wild alfalfa ^24^. Although consistent with a domestication bottleneck, these findings may depend on marker choice, genomic scale and sampling, given only two loci and possible selective effects. Alfalfa is an outcrossing autotetraploid commonly maintained as heterogeneous synthetic populations ^13,21,48^, in which tetrasomic inheritance, multi-allelic heterozygosity and recurrent intermating can buffer genetic diversity loss, while inbreeding depression favors breeding systems that maintain recombination among multiple parents ^49,50^. High present-day diversity may therefore reflect retained variation, subsequent crop–wild introgression, exchange among cultivated populations and recurrent breeding-mediated recombination. Previous studies likewise report high diversity and limited differentiation among cultivated populations ^48,51^, along with regional structure and extensive gene flow ^27–29,52^.

Gene flow from other subspecies also contributed to genetic variation in cultivated germplasm, as supported by migration edges linking *falcata* to EASIA and SCAND and admixture signals involving *falcata* in EASIA, SCAND and NAMER. These results support *falcata*-related ancestry in these cultivated clusters, although weaker introgression signals in other groups cannot be excluded. This pattern is consistent with the long history of incorporating *falcata*-related germplasm into cultivated alfalfa for adaptation to colder environments ^53^. Whole-genome studies have linked intersubspecific introgression to climate-associated variation and stress-related functions ^54^, and Eurasian contributions are documented in North American pedigrees ^25^. Although our analyses did not establish the adaptive significance of this introgression or identify the genomic regions and ancestral donors involved, EASIA also showed admixture involving *varia*, suggesting possible genetic exchange through already admixed lineages. The effects of such introgression may depend on genetic background, as *sativa* × *falcata* crosses can exhibit forage-yield heterosis without consistently superior long-term performance ^55,56^, while introgression may introduce climate-associated variants alongside an increased additive deleterious burden ^54^. Overall, these findings highlight intersubspecific introgression as an additional source of genetic variation in cultivated alfalfa, with potentially variable evolutionary and agronomic consequences.

Alfalfa diversity should therefore be conserved and used beyond taxonomic labels. Genomic information can complement morphology and passport taxonomy in genebank curation, while geographically representative conservation is needed to retain distinct components of diversity. CAUME, IRTUR, SAARA and SPAIN capture differentiated components of wild *sativa* diversity, whereas *falcata*, *varia* and *caerulea* broaden the variation available for targeted pre-breeding. The *M. sativa* complex reflects a history of differentiation without complete isolation, and cultivated alfalfa is best explained by a single primary domestication followed by geographically structured exchange with wild *sativa* and additional, uneven gene flow across the complex. Distinguishing these layers shows that regional affinities reflect subsequent gene flow and diversification rather than multiple domestication origins, providing a framework for understanding how genomic diversity accumulated during the expansion and diversification of alfalfa.

## 4. Methods

### Plant material

We genotyped 1,813 samples representing 1,737 unique accessions of the *M. sativa* complex, comprising *sativa* (n = 1,368 accessions), *falcata* (n = 114), *caerulea* (n = 77) and *varia* (n = 127); 51 accessions lacked subspecific classification in their passport records. An additional accession of *Medicago radiata* L. was included as an outgroup for population graph analyses. Samples were obtained from the Australian Pastures Genebank (APG), the USDA National Plant Germplasm System (NPGS, USA), the Centre de Ressources Biologiques Prairies (INRAE, France), and breeding programmes contributing varieties and elite populations. The collection included cultivated and wild material spanning the major temperate regions in which these subspecies occur. Passport information and geographic origin are provided in Supplementary Table 11.

### Genotyping-by-sequencing

Genotyping was performed in two sequencing batches comprising 619 and 1,194 samples generated in 2022 and 2025, respectively. For quality control, 70 accessions were technically replicated (64 twice and six three times). Genotyping-by-sequencing (GBS) ^57^ was performed using a double-digest PstI–MseI protocol ^52,58^. Reads generated in both 2022 and 2025 were mapped to the reference sequence of the MilkyMax genotype (Pégard et al., unpublished data). Each accession was represented by 100 plants from which DNA was extracted from pooled leaflets. This pooling strategy has previously been shown to produce highly reproducible allele frequency estimates in alfalfa that are closely concordant with individual-based estimates (*r* > 0.99) ^59^.

Reads were processed using GBprocesS ^60^ and aligned to the reference sequence using BWA-MEM ^61^. Variant calling and allele-count extraction were performed using a custom pipeline. For each sample, the number of reads per genomic position and nucleotide (A, T, G, C) was first extracted using bam-readcount ^62^. Alternative-allele read counts (AD) and total read depth (DP) were subsequently extracted using bcftools v1.18 ^63^. Sample–locus observations with read depths below 30 or above 400 were treated as missing. Allele frequencies were estimated as the ratio of alternative-allele read counts to total read depth, initially yielding data for 1,565,395 genomic positions.

### SNP and sample quality filtering

SNP and sample filtering were performed independently within each sequencing batch before combining the data. SNPs with more than 10% missing data within a batch were removed. Among the remaining loci, SNPs were retained when the minor allele frequency (MAF) was at least 1% across samples and at least 5% in five or more samples. Only SNPs satisfying these criteria in both sequencing batches were retained, yielding 89,628 SNPs.

Samples with more than 5% missing data across the retained SNPs were then excluded, leaving 1,625 samples (Supplementary Table 12). SNPs without missing data across the retained samples were subsequently selected, yielding a complete-case dataset of 28,000 SNPs. Allele-frequency concordance between sequencing batches and among replicated accessions was evaluated using Pearson correlations (Supplementary Fig. 13). Technical replicates were then merged by averaging allele-frequency estimates, reducing the dataset to 1,586 unique accessions.

Linkage disequilibrium (LD) was quantified as the squared partial correlation between SNP pairs ^64,65^ using the R package corpcor ^66^. Mean LD was short, with mean *r*^2^ below 0.05 among SNP pairs separated by less than 500 bp and below 0.02 beyond 500 bp, although 2.41% of pairs separated by more than 2 kb retained *r*^2^ > 0.1 (Supplementary Fig. 14). To reduce marker non-independence while retaining genomic coverage, LD pruning was performed using a custom script in 5-kb sliding windows advanced in 1-kb increments. Within each window, the SNP involved in the greatest number of pairs with *r*^2^ > 0.1 was iteratively removed and partial correlations were recalculated until no pair exceeded the threshold. This procedure yielded 14,973 approximately independent SNPs.

The LD-pruned dataset was used for analyses based on covariance patterns, including genetic clustering, principal component analysis and TreeMix, to reduce redundancy among correlated SNPs and prevent particular genomic regions from receiving disproportionate weight, whereas the complete-case dataset was used for genetic diversity and differentiation, *f_3_* admixture tests and demographic analyses, for which retaining more loci improves genomic representation and statistical precision.

### Ploidy determination

Based on established cytogenetic characteristics, *caerulea* and *sativa* accessions were treated as diploid and tetraploid, respectively. Ploidy was determined by flow cytometry for a subset of *falcata* and *varia* accessions (n = 25 and n = 20, respectively), both of which occur as diploid and tetraploid cytotypes. For each accession, ten silica gel-dried leaflets were pooled and finely chopped in 400 μl Nuclei Extraction Buffer (CyStain UV Precise P, Sysmex Partec). Nuclear suspensions were filtered and stained with 1.6 ml Staining Buffer containing DAPI (CyStain UV Precise P, Sysmex Partec) and analyzed using a CyFlow Space flow cytometer (Sysmex Partec). Ploidy assignments were made by comparison with reference accessions of known ploidy.

When diploid and tetraploid cytotypes were analyzed jointly, *falcata* and *varia* accessions with uncertain ploidy (n = 47 and 23, respectively) were assumed to be tetraploid solely to estimate the number of gene copies represented in each accession. When cytotypes were analyzed separately, only accessions with unambiguous ploidy assignments were retained.

### Genomic evaluation of passport taxonomic assignments

Passport subspecies classifications were evaluated against genome-wide variation using discriminant analysis of principal components (DAPC). Analyses were performed using the LD-pruned SNP dataset, with passport-assigned *sativa*, *falcata*, *caerulea* and *varia* used as prior groups. DAPC was implemented using the R package adegenet ^67,68^. The number of principal components (PCs) retained was selected using 30 cross-validation replicates, with 90% of passport-annotated accessions used for training in each replicate. Allele frequencies were centered but not scaled. A final DAPC model was fitted to all passport-annotated accessions, and taxonomic concordance was calculated as the proportion assigned to the corresponding passport subspecies. The same model was used to classify accessions lacking subspecific annotation.

Assignments with a maximum estimated membership probability below 0.90 were considered ambiguous and excluded from downstream analyses (n = 88). Subsequent subspecies-level analyses used these DAPC-based taxonomic assignments.

### Genetic structure

Fine-scale genetic structure was evaluated separately within each subspecies using the LD-pruned SNP dataset to avoid the dominant influence of among-subspecies divergence. Within *sativa*, cultivated and wild accessions were analyzed separately according to passport cultivation status to distinguish geographic structure in wild germplasm from structure associated with crop diversification.

Genetic clusters were inferred using the function *find.clusters* in the R package adegenet ^67,68^. This procedure first reduced the SNP data by principal component analysis, retaining components that explained 99% of the variance, and subsequently applied *k*-means clustering. Values of K = 1–20 were evaluated, and the number of clusters for each analysis group was selected from the Bayesian Information Criterion (BIC) profile. For each set of inferred clusters, the number of PCs retained in the DAPC was selected by cross-validation using 30 replicates, with 90% of accessions used for training in each replicate. DAPC was then used to summarize and visualize genetic differentiation among the inferred clusters and to estimate cluster membership probabilities. Accessions with maximum estimated membership probabilities ≥0.95 were considered confidently assigned and retained for cluster-level analyses. Cluster names were assigned after clustering based on the geographic composition of accessions within each group.

### Genetic diversity and differentiation

Broad genomic relationships among subspecies were visualized by principal component analysis (PCA) of the LD-pruned SNP dataset using the function *prcomp* in R. SNP allele frequencies were centered but not scaled, and the first two principal components were used to summarize the major axes of genome-wide variation.

Genetic diversity and differentiation were estimated at the 28,000 loci in the complete-case SNP dataset using the corresponding Pool-GBS read counts. Expected heterozygosity (*H_e_*) was estimated from read counts using the function *compute.fstats* in the R package poolfstat ^69,70^. For grouped estimates, read counts were aggregated across accessions within each subspecies, cultivation-status group or genetic cluster before calculating *H_e_*. Polymorphic loci were calculated from mean accession allele frequencies within each group as the proportion of SNPs with frequencies between 0.05 and 0.95. Pairwise *F_ST_* was estimated from read counts aggregated within groups using the Pool-Seq ANOVA estimator implemented in the R package poolfstat ^69,70^.

### Wild genetic affinities of cultivated accessions

To quantify genetic affinities between cultivated germplasm and geographically structured wild *sativa*, cultivated accessions were projected onto the DAPC discriminant space defined exclusively by the wild *sativa* clusters. The number of retained principal components was selected using 30 cross-validation replicates with 90% of wild accessions used for training in each replicate. Allele frequencies were centered but not scaled. A final DAPC was fitted to the wild accessions, and cultivated accessions were projected using the function *predict.dapc* in the R package adegenet ^67,68^. Estimated membership probabilities were interpreted as measures of relative genetic affinity to contemporary wild clusters rather than as historical ancestry proportions and were summarized as mean probabilities within each cultivated cluster.

### Genetic relationships and gene flow

Historical relationships were evaluated using TreeMix v1.13 ^33^, which models relationships among populations from allele-frequency covariance and allows migration edges to account for deviations from a strictly bifurcating history. Analyses were conducted at two levels of grouping: among six subspecies/cytotype groups comprising wild *sativa*, *caerulea*, diploid and tetraploid *falcata*, and diploid and tetraploid *varia*, and among the 21 genetic clusters. Both analyses used the LD-pruned SNP dataset, with the *M. radiata* accession used to root the graphs.

Because TreeMix requires integer allele counts, allele frequencies were converted to depth-weighted effective counts. For accession *i* at a given SNP, the effective number of sampled gene copies was calculated as *n_e_*= *nc* / (*n + c*), where *n* was the number of pooled gene copies, calculated as the number of sampled plants multiplied by ploidy, and *c* was sequencing depth. For alternative-allele frequency *p*, effective counts for the alternative and reference alleles were calculated as *pn_e_* and (1 – *p*)*n_e_*, respectively. These weighted contributions were summed across accessions within each group on the continuous scale and rounded once after group-level aggregation to obtain the integer counts required by TreeMix.

Graphs were inferred with 0–10 migration edges (*m* = 0–10), using 10 independent runs for each value of *m* and a block size of 100 SNPs. The optimal number of migration edges was selected using the Evanno-like criterion implemented in OptM ^71^, together with changes in the proportion of allele-frequency covariance explained by successive migration edges. Topological support was assessed using 1,000 bootstrap replicates generated by resampling SNP blocks ^72^. A majority-rule consensus tree was constructed using PHYLIP Consense v3.697 ^73^, after which migration edges were re-estimated on the fixed consensus topology. Model fit was additionally evaluated from the residual covariance matrix.

### Admixture tests

Evidence of admixture was evaluated using the *f_3_* statistic implemented in the R package poolfstat ^32,34,69,70^. Analyses used the corresponding read counts at loci in the complete-case SNP dataset.

For a target group C and reference groups A and B, *f_3_*(C;A,B) measures the covariance of allele-frequency differences between the target and each reference group across loci. Negative values indicate that the target is inconsistent with a simple unadmixed tree relating the three groups and may reflect ancestry related to both reference groups.

Tests were performed at two levels of grouping. At the subspecies level, each subspecies was evaluated as a target using pairwise combinations of the remaining subspecies as reference groups, with *sativa* represented exclusively by wild accessions. At the cluster level, each cultivated cluster was evaluated as a target using pairwise combinations of wild *sativa*, *falcata*, *caerulea* and *varia* as reference groups. Read counts were aggregated across accessions within each target and reference group before calculating *f_3_*. Standard errors and Z-scores were estimated by block jackknife using blocks of 50 SNPs, and Z < −3 was considered significant evidence of admixture.

### Site-frequency-spectrum construction and demographic inference

Demographic history was inferred using fastsimcoal2 v2.8 ^30,31,74^, a coalescent-based framework that estimates demographic parameters by maximizing the composite likelihood of observed site-frequency spectra (SFSs). Alternative demographic scenarios were compared at three complementary levels: across six subspecies/cytotype groups within the *M. sativa* complex, among wild *sativa* clusters, and for the origin of cultivated *sativa*.

Pairwise two-dimensional SFSs were constructed using the corresponding read counts at loci in the complete-case SNP dataset. For each SNP, counts were aggregated across accessions within each group and used to estimate group-level allele frequencies. These frequencies were converted to allele counts corresponding to 30 gene copies per group using binomial sampling implemented in the R package genomalicious ^75^, thereby standardizing sample size across groups while maintaining computational tractability. Pairwise SFSs were constructed for all required pairwise combinations of groups and folded using minor allele frequencies.

For each demographic scenario, parameter estimation was performed using 50 independent runs initialized with different random seeds. Each run comprised 50 Expectation Conditional Maximization (ECM) cycles (-L 50) and 200,000 coalescent simulations (-n 200000) per likelihood estimation. For each scenario, the run with the highest composite log-likelihood was retained. Model support was evaluated using the Akaike Information Criterion (AIC) ^76^, calculated from the maximum composite log-likelihood and the number of free parameters.

Uncertainty in parameter estimates for the best-supported model was assessed by non-parametric block bootstrap. One hundred bootstrap datasets were generated by resampling 2-kb genomic blocks with replacement. Pairwise folded SFSs were reconstructed for each replicate using the same binomial sampling and folding procedures as for the original dataset. The best-supported model was then re-estimated using 20 ECM cycles and 200,000 coalescent simulations, with optimization initialized from the maximum-likelihood estimates of the original analysis using --initValues. Ninety-five per cent confidence intervals were obtained from the 2.5th and 97.5th percentiles of the bootstrap distributions.

Because the SFSs were constructed from an ascertained SNP panel, analyses were performed with the -0 option, excluding monomorphic sites from likelihood calculations. The absolute temporal scale was anchored using fixed event times specified in the demographic model files, rather than by mutation-rate calibration. Demographic times were estimated in generations, with a three-year generation interval used for calendar-year interpretations. Effective population sizes were converted from gene copies to numbers of individuals by dividing by ploidy. Full parameter constraints, fixed event times and model structures are provided in the corresponding .est and .tpl files (see Data Availability).

### Demographic modeling of the M. sativa complex

To reconstruct relationships among the major lineages of the *M. sativa* complex, 16 demographic models were compared among six lineage groups defined by subspecies and cytotype: *sativa*, *caerulea*, diploid and tetraploid *falcata*, and diploid and tetraploid *varia*, with *sativa* represented exclusively by wild accessions (Supplementary Fig. 3). Across all models, *sativa* was constrained to descend from a *caerulea*-related lineage, consistent with previous evidence ^12,18^, while tetraploid *falcata* was assumed to derive from the diploid *falcata* lineage. Because the evolutionary placement of *varia* has long been uncertain, particularly in light of its intermediate morphology, alternative models were formulated to test both bifurcating and reticulate histories involving this lineage. The 16 models combined four alternative evolutionary scenarios with four gene-flow regimes: no gene flow, ancestral gene flow, recent gene flow, or both ancestral and recent gene flow.

### Demographic modeling of wild sativa

To establish the wild demographic backbone for subsequent tests of cultivated origins, nine demographic scenarios were compared among the four wild *sativa* clusters identified by DAPC (Supplementary Fig. 7). The models represented alternative orders and nesting of divergence events among these clusters. Because historical hypotheses have emphasized Western and Central Asia or the Caucasus as important regions in the early history of *sativa* ^1,21,35^, the models alternatively placed the Irano-Turanian Region cluster (IRTUR) or the Caucasus and Mediterranean Basin cluster (CAUME) in the deepest-branching position, while varying the subsequent relationships of the Spain (SPAIN) and South Asia and Arabian Peninsula (SAARA) clusters.

### Demographic modeling of the origin of cultivated sativa

Using the best-supported wild topology as a demographic backbone, we compared alternative scenarios for the origin and subsequent diversification of cultivated *sativa*. To retain major geographic structure while limiting model complexity, cultivated diversity was represented by four groups. East Asia (EASIA), Central Asia and the Near East (CANEA), and South Asia and the Middle East (SAMEA) were retained as individual DAPC-defined clusters, whereas Scandinavia (SCAND), Western and Central Europe (WCEUR), Southern and Eastern Europe (SEEUR), North America (NAMER) and South America (SAMER) were combined into a composite European–American group (EURAM) based on their predominant affinity to CAUME in the wild-affinity analysis. These cultivated groups were modeled jointly with the four wild *sativa* clusters: CAUME, IRTUR, SAARA and SPAIN. Relationships among wild clusters were constrained to the topology of the best-supported wild-only model, while their demographic parameters were re-estimated jointly within each cultivated model.

Three scenarios representing one, two or three domestication events were compared (Supplementary Fig. 10). The choice of candidate wild-related lineages and admixture sources was informed by the wild-affinity analysis described above. The single-origin model assumed that all cultivated groups descended from a shared CAUME-related cultivated lineage, followed by pulse admixture from the IRTUR-related lineage into CANEA and EASIA and from the SAARA-related lineage into SAMEA. The two-origin model assumed a CAUME-related origin for EURAM and SAMEA and an independent IRTUR-related origin for CANEA and EASIA, followed by pulse admixture from the SAARA-related lineage into SAMEA and from the CAUME-related lineage into EASIA. The three-origin model assumed separate CAUME-, IRTUR- and SAARA-related origins for EURAM, CANEA–EASIA and SAMEA, respectively, followed by pulse admixture from the CAUME-related lineage into the Asian cultivated groups. Each ancestral cultivated lineage was modeled with an instantaneous bottleneck following divergence from its corresponding wild-related lineage, allowing for a domestication-associated reduction in effective population size.

### Data visualization

Figures were generated in R, primarily using ggplot2 ^77^ and ggtree ^78^, and assembled with patchwork ^79^ and cowplot ^80^. Country boundaries from Natural Earth were accessed using the R package rnaturalearth ^81^ and handled using sf ^82^. Collection coordinates were used when available; where precise coordinates were unavailable, accessions were placed schematically within their reported country, with broad subspecies- or cluster-specific geographic anchors used only to guide within-country placement. Schematic locations and other graphical positioning choices were used exclusively for visualization and were not included in genetic analyses.

### Use of generative AI in manuscript preparation

ChatGPT (OpenAI) was used during manuscript preparation to assist with drafting portions of the text and improving language, clarity and readability. All AI-assisted content was critically reviewed, edited and verified by the authors, who take full responsibility for the scientific accuracy, interpretations and conclusions of the manuscript.

## 5. Acknowledgments

We thank the seed companies and institutes that provided us with seeds of their accessions: AAFC, AgriObtentions, Agricultural Institute Osijek, Alforex, ART, Australian Pastures Genebank of SARDI, Barenbrug, Cérience, CGS Sementi, CRB Prairies of INRAE, CREA, DLF Seeds, Forage Genetics, Foratec Argentina, IFVCNS, IKBKS, INTA, Lantmännen, NordGen, RAGT-2n, USDA-GRIN. We also thank the technical staff at INRAE (URP3F and GeT-PlaGe) and SARDI for their substantial contributions to accession collection and genotyping.

## 6. Author Contributions

Conceptualization: I.A.-R., M.P., J.B.-P. and B.J.; Methodology: I.A.-R., M.P., J.B.-P. and B.J.; Software: I.A.-R. and M.P.; Formal analysis: I.A.-R.; Investigation: I.A.-R. and A.H.; Data curation: I.A.-R.; Validation: I.A.-R., M.P., P.B., J.B.-P. and B.J.; Visualization: I.A.-R.; Supervision: M.P., P.B., J.B.-P. and B.J.; Resources: A.H. and B.J.; Funding acquisition: A.H. and B.J.; Project administration: A.H. and B.J.; Writing – original draft: I.A.-R.; Writing – review & editing: M.P., P.B., J.B.-P., A.H. and B.J. All authors reviewed and approved the final manuscript.

## 9. Data Availability

The genomic datasets generated in this study, including the filtered variant call format (VCF) file and the allele-frequency matrix with associated accession metadata, are available at *link_to_come*. Genotyping data are also available through Germinate (*link_to_come*), with bidirectional links to the corresponding accessions in Genesys PGR (https://www.genesys-pgr.org/).

## 10. Code Availability

All custom R scripts used for data processing, quality control, genetic analyses, demographic inference and visualization are available at *link_to_come*. The repository also includes the fastsimcoal2 model specification (.tpl) and parameter estimation (.est) files used to evaluate alternative demographic scenarios.

