## Supplementary tables for "Resolving the evolution of the *Medicago sativa* complex and the origin of alfalfa domestication"


### Table of Contents:



| Table | Page |
| --- | --- |
| **Supplementary Table 1 \|** Passport taxonomy and DAPC-based taxonomic assignments for *M. sativa* accessions. | 1 |
| **Supplementary Table 2 \|** $f_3$ admixture statistics for pairwise source combinations. | 30 |
| **Supplementary Table 3 \|** Comparison of alternative demographic histories for the *M. sativa* complex. | 32 |
| **Supplementary Table 4 \|** Maximum-likelihood parameter estimates and 95% CI for the best-supported demographic model for the *M. sativa* complex. | 34 |
| **Supplementary Table 5 \|** Composition of the 21 DAPC-identified genetic clusters. | 35 |
| **Supplementary Table 6 \|** Pairwise $F_{ST}$ matrix among the 21 genetic clusters. | 76 |
| **Supplementary Table 7 \|** Estimated affinity proportions of cultivated accessions to the wild *sativa* clusters. | 77 |
| **Supplementary Table 8 \|** Comparison of alternative demographic models for wild *sativa* clusters. | 95 |
| **Supplementary Table 9 \|** Comparison of alternative demographic models for origin of cultivated *sativa* | 96 |
| **Supplementary Table 10 \|** Maximum-likelihood parameter estimates and 95% CI for the best-supported demographic model of cultivated *sativa*. | 97 |
| **Supplementary Table 11 \|** Passport data for *M. sativa* accessions included in this study. | 98 |
| **Supplementary Table 12** \| Per-accession missing data rate. | 150 |

**Supplementary Table 1 | Passport taxonomy and DAPC-based taxonomic assignments for *Medicago sativa* accessions.** Original accession names and corresponding passport IDs are provided in **Supplementary Table 11**.

| code | taxon_passport | taxon_dapc | maximum_membership_probalility | ambiguous |
| --- | --- | --- | --- | --- |
| ENV_2025_03_0319 | sativa | sativa | 0.997375678 | FALSE |
| ENV_2025_03_0320 | sativa | sativa | 0.992566839 | FALSE |
| ENV_2025_03_0409 | sativa | sativa | 0.997710169 | FALSE |
| ENV_2025_03_0410 | sativa | sativa | 0.997804765 | FALSE |
| ENV_2025_03_0411 | sativa | sativa | 0.993375123 | FALSE |
| ENV_2025_03_0412 | sativa | sativa | 0.997336353 | FALSE |
| ENV_2025_03_0413 | sativa | sativa | 0.998726709 | FALSE |
| ENV_2025_03_0414 | sativa | sativa | 0.998650685 | FALSE |
| ENV_2025_03_0415 | sativa | sativa | 0.998249798 | FALSE |
| ENV_2025_03_0416 | sativa | sativa | 0.998241121 | FALSE |
| ENV_2025_03_0065 | sativa | sativa | 0.994607069 | FALSE |
| ENV_2025_03_0066 | sativa | sativa | 0.997464696 | FALSE |
| ENV_2025_03_0067 | sativa | sativa | 0.997671055 | FALSE |
| ENV_2025_03_0068 | sativa | sativa | 0.998180788 | FALSE |
| ENV_2025_03_0069 | sativa | sativa | 0.998221164 | FALSE |
| ENV_2025_03_0070 | sativa | sativa | 0.998443356 | FALSE |
| ENV_2025_03_0071 | sativa | sativa | 0.998086893 | FALSE |
| ENV_2025_03_0072 | sativa | sativa | 0.998526401 | FALSE |
| ENV_2025_03_0161 | sativa | sativa | 0.998101457 | FALSE |
| ENV_2025_03_0163 | sativa | sativa | 0.998457895 | FALSE |
| ENV_2025_03_0164 | sativa | sativa | 0.998597646 | FALSE |
| ENV_2025_03_0165 | sativa | sativa | 0.998413989 | FALSE |
| ENV_2025_03_0166 | sativa | sativa | 0.994824998 | FALSE |
| ENV_2025_03_0167 | sativa | sativa | 0.998402429 | FALSE |
| ENV_2025_03_0168 | sativa | sativa | 0.997643819 | FALSE |
| ENV_2025_03_0258 | sativa | sativa | 0.998761358 | FALSE |
| ENV_2025_03_0259 | sativa | sativa | 0.998443446 | FALSE |
| ENV_2025_03_0260 | sativa | sativa | 0.999000206 | FALSE |
| ENV_2025_03_0261 | sativa | sativa | 0.998542573 | FALSE |
| ENV_2025_03_0262 | sativa | sativa | 0.998811625 | FALSE |
| ENV_2025_03_0263 | sativa | sativa | 0.998371909 | FALSE |
| ENV_2025_03_0264 | sativa | sativa | 0.99890771 | FALSE |
| ENV_2025_06_0065 | sativa | sativa | 0.995626969 | FALSE |
| ENV_2025_06_0066 | sativa | sativa | 0.992745184 | FALSE |
| ENV_2025_06_0067 | sativa | sativa | 0.994661217 | FALSE |
| ENV_2025_06_0068 | sativa | sativa | 0.993307698 | FALSE |
| ENV_2025_06_0069 | sativa | sativa | 0.995332514 | FALSE |
| ENV_2025_06_0070 | sativa | sativa | 0.995454682 | FALSE |
| ENV_2025_06_0071 | sativa | sativa | 0.978846156 | FALSE |
| ENV_2025_06_0072 | sativa | sativa | 0.997010363 | FALSE |
| ENV_2025_03_0554 | sativa | sativa | 0.997111641 | FALSE |
| ENV_2025_03_0555 | sativa | sativa | 0.998146068 | FALSE |
| ENV_2025_03_0556 | varia | sativa | 0.982929969 | FALSE |
| ENV_2025_03_0557 | sativa | sativa | 0.998886529 | FALSE |
| ENV_2025_03_0558 | sativa | sativa | 0.99830898 | FALSE |
| ENV_2025_03_0559 | sativa | sativa | 0.998272676 | FALSE |
| ENV_2025_03_0560 | sativa | sativa | 0.997784769 | FALSE |
| ENV_2025_03_0489 | sativa | sativa | 0.99818844 | FALSE |
| ENV_2025_03_0273 | sativa | sativa | 0.997792164 | FALSE |
| ENV_2025_03_0274 | sativa | sativa | 0.998129857 | FALSE |
| ENV_2025_03_0490 | sativa | sativa | 0.993484404 | FALSE |

| code | taxon_passport | taxon_dapc | maximum_membership_probalility | ambiguous |
| --- | --- | --- | --- | --- |
| ENV_2025_03_0275 | sativa | sativa | 0.998488157 | FALSE |
| ENV_2025_03_0491 | sativa | sativa | 0.996062918 | FALSE |
| ENV_2025_03_0276 | sativa | sativa | 0.99764139 | FALSE |
| ENV_2025_03_0277 | sativa | sativa | 0.999427593 | FALSE |
| ENV_2025_03_0278 | sativa | sativa | 0.999231092 | FALSE |
| ENV_2025_03_0279 | sativa | sativa | 0.999419158 | FALSE |
| ENV_2025_03_0280 | sativa | sativa | 0.999317889 | FALSE |
| ENV_2025_03_0177 | sativa | sativa | 0.999117368 | FALSE |
| ENV_2025_03_0492 | sativa | sativa | 0.999520743 | FALSE |
| ENV_2025_03_0493 | sativa | sativa | 0.999493729 | FALSE |
| ENV_2025_03_0494 | sativa | sativa | 0.999558428 | FALSE |
| ENV_2025_03_0178 | sativa | sativa | 0.998076401 | FALSE |
| ENV_2025_03_0179 | sativa | sativa | 0.998970333 | FALSE |
| ENV_2025_03_0180 | sativa | sativa | 0.998623028 | FALSE |
| ENV_2025_03_0495 | sativa | sativa | 0.971542181 | FALSE |
| ENV_2025_03_0181 | sativa | sativa | 0.99205158 | FALSE |
| ENV_2025_03_0496 | sativa | sativa | 0.994127572 | FALSE |
| ENV_2025_03_0385 | sativa | sativa | 0.986287235 | FALSE |
| ENV_2025_03_0386 | sativa | sativa | 0.997226815 | FALSE |
| ENV_2025_03_0387 | sativa | sativa | 0.998012497 | FALSE |
| ENV_2025_03_0388 | sativa | sativa | 0.994079662 | FALSE |
| ENV_2025_03_0182 | sativa | sativa | 0.998185998 | FALSE |
| ENV_2025_03_0389 | sativa | sativa | 0.998414829 | FALSE |
| ENV_2025_03_0390 | sativa | sativa | 0.996058771 | FALSE |
| ENV_2025_03_0391 | sativa | sativa | 0.993802295 | FALSE |
| ENV_2025_03_0392 | sativa | sativa | 0.996174524 | FALSE |
| ENV_2025_03_0009 | sativa | sativa | 0.998545803 | FALSE |
| ENV_2025_03_0183 | sativa | sativa | 0.998903463 | FALSE |
| ENV_2025_03_0184 | sativa | sativa | 0.99880957 | FALSE |
| ENV_2025_03_0010 | sativa | sativa | 0.998896106 | FALSE |
| ENV_2025_03_0011 | sativa | sativa | 0.997401316 | FALSE |
| ENV_2025_03_0012 | sativa | sativa | 0.998929623 | FALSE |
| ENV_2025_03_0013 | sativa | sativa | 0.996874733 | FALSE |
| ENV_2025_03_0014 | sativa | sativa | 0.998675145 | FALSE |
| ENV_2025_03_0015 | sativa | sativa | 0.99888399 | FALSE |
| ENV_2025_03_0016 | varia | sativa | 0.998613502 | FALSE |
| ENV_2025_03_0105 | sativa | sativa | 0.998978634 | FALSE |
| ENV_2025_03_0106 | sativa | sativa | 0.997708637 | FALSE |
| ENV_2025_03_0107 | sativa | sativa | 0.999438324 | FALSE |
| ENV_2025_03_0109 | sativa | sativa | 0.998568522 | FALSE |
| ENV_2025_03_0110 | sativa | sativa | 0.997246566 | FALSE |
| ENV_2025_03_0111 | sativa | sativa | 0.998842524 | FALSE |
| ENV_2025_03_0112 | sativa | sativa | 0.998478808 | FALSE |
| ENV_2025_06_0009 | sativa | sativa | 0.996080251 | FALSE |
| ENV_2025_06_0010 | sativa | sativa | 0.994578735 | FALSE |
| ENV_2025_06_0011 | sativa | sativa | 0.994911943 | FALSE |
| ENV_2025_06_0012 | sativa | sativa | 0.994212189 | FALSE |
| ENV_2025_06_0013 | sativa | sativa | 0.995774492 | FALSE |
| ENV_2025_06_0015 | sativa | sativa | 0.998103884 | FALSE |
| ENV_2025_06_0016 | sativa | sativa | 0.995871102 | FALSE |
| ENV_2025_03_0481 | falcata | falcata | 0.999778314 | FALSE |
| ENV_2025_03_0482 | sativa | sativa | 0.995636575 | FALSE |
| ENV_2025_03_0483 | sativa | sativa | 0.998490019 | FALSE |
| ENV_2025_03_0484 | sativa | sativa | 0.998779843 | FALSE |
| ENV_2025_03_0485 | sativa | sativa | 0.999053888 | FALSE |

| code | taxon_passport | taxon_dapc | maximum_membership_probalility | ambiguous |
| --- | --- | --- | --- | --- |
| ENV_2025_03_0486 | sativa | sativa | 0.998853513 | FALSE |
| ENV_2025_03_0487 | sativa | sativa | 0.998250627 | FALSE |
| ENV_2025_03_0488 | sativa | sativa | 0.9991819 | FALSE |
| ENV_2025_03_0001 | sativa | sativa | 0.999334892 | FALSE |
| ENV_2025_03_0002 | sativa | sativa | 0.999158025 | FALSE |
| ENV_2025_03_0003 | sativa | sativa | 0.891707764 | TRUE |
| ENV_2025_03_0004 | sativa | sativa | 0.99798658 | FALSE |
| ENV_2025_03_0005 | sativa | sativa | 0.997994008 | FALSE |
| ENV_2025_03_0006 | sativa | sativa | 0.998848723 | FALSE |
| ENV_2025_03_0007 | sativa | sativa | 0.99866572 | FALSE |
| ENV_2025_03_0008 | sativa | sativa | 0.998664151 | FALSE |
| ENV_2025_06_0003 | sativa | sativa | 0.977268063 | FALSE |
| ENV_2025_06_0004 | sativa | sativa | 0.995849881 | FALSE |
| ENV_2025_06_0005 | sativa | sativa | 0.961704253 | FALSE |
| ENV_2025_06_0006 | sativa | sativa | 0.997549257 | FALSE |
| ENV_2025_03_0393 | sativa | sativa | 0.997444814 | FALSE |
| ENV_2025_03_0394 | sativa | sativa | 0.992690976 | FALSE |
| ENV_2025_03_0395 | sativa | sativa | 0.997849496 | FALSE |
| ENV_2025_03_0396 | sativa | sativa | 0.990472379 | FALSE |
| ENV_2025_03_0397 | sativa | sativa | 0.998423717 | FALSE |
| ENV_2025_03_0399 | sativa | sativa | 0.998960321 | FALSE |
| ENV_2025_03_0400 | sativa | sativa | 0.967182359 | FALSE |
| ENV_2025_03_0289 | sativa | falcata | 0.624463928 | TRUE |
| ENV_2025_03_0290 | sativa | sativa | 0.99425697 | FALSE |
| ENV_2025_03_0291 | sativa | sativa | 0.995506315 | FALSE |
| ENV_2025_03_0292 | sativa | sativa | 0.986379309 | FALSE |
| ENV_2025_03_0293 | sativa | sativa | 0.99500299 | FALSE |
| ENV_2025_03_0294 | sativa | sativa | 0.990425875 | FALSE |
| ENV_2025_03_0295 | sativa | sativa | 0.993610013 | FALSE |
| ENV_2025_03_0296 | sativa | sativa | 0.997521155 | FALSE |
| ENV_2025_03_0297 | sativa | sativa | 0.996210085 | FALSE |
| ENV_2025_03_0298 | sativa | sativa | 0.998349329 | FALSE |
| ENV_2025_03_0299 | sativa | sativa | 0.997581063 | FALSE |
| ENV_2025_03_0300 | sativa | sativa | 0.998413465 | FALSE |
| ENV_2025_03_0301 | sativa | sativa | 0.998621367 | FALSE |
| ENV_2025_03_0302 | sativa | sativa | 0.995389822 | FALSE |
| ENV_2025_03_0303 | sativa | sativa | 0.996569402 | FALSE |
| ENV_2025_03_0304 | sativa | sativa | 0.998853379 | FALSE |
| ENV_2025_03_0097 | sativa | sativa | 0.999053952 | FALSE |
| ENV_2025_03_0098 | sativa | sativa | 0.99870304 | FALSE |
| ENV_2025_03_0281 | sativa | caerulea | 1 | FALSE |
| ENV_2025_03_0329 | sativa | falcata | 0.999958659 | FALSE |
| ENV_2025_03_0283 | sativa | falcata | 0.999756413 | FALSE |
| ENV_2025_03_0330 | sativa | falcata | 0.999926246 | FALSE |
| ENV_2025_03_0331 | sativa | falcata | 0.999998205 | FALSE |
| ENV_2025_03_0099 | sativa | falcata | 0.760168623 | TRUE |
| ENV_2025_03_0100 | sativa | sativa | 0.998614647 | FALSE |
| ENV_2025_03_0101 | sativa | sativa | 0.999523356 | FALSE |
| ENV_2025_03_0102 | sativa | sativa | 0.997734868 | FALSE |
| ENV_2025_03_0103 | sativa | sativa | 0.995481111 | FALSE |
| ENV_2025_03_0104 | sativa | sativa | 0.954773738 | FALSE |
| ENV_2025_03_0505 | sativa | sativa | 0.982981968 | FALSE |
| ENV_2025_03_0506 | sativa | sativa | 0.988925208 | FALSE |
| ENV_2025_03_0507 | sativa | sativa | 0.983570224 | FALSE |
| ENV_2025_03_0508 | sativa | sativa | 0.99474992 | FALSE |

| code | taxon_passport | taxon_dapc | maximum_membership_probalility | ambiguous |
| --- | --- | --- | --- | --- |
| ENV_2025_03_0509 | sativa | sativa | 0.992092996 | FALSE |
| ENV_2025_03_0510 | sativa | sativa | 0.943882706 | FALSE |
| ENV_2025_03_0511 | sativa | sativa | 0.995130196 | FALSE |
| ENV_2025_03_0512 | sativa | sativa | 0.999048688 | FALSE |
| ENV_2025_03_0113 | sativa | sativa | 0.998983754 | FALSE |
| ENV_2025_03_0114 | sativa | sativa | 0.998989204 | FALSE |
| ENV_2025_03_0115 | sativa | sativa | 0.998934222 | FALSE |
| ENV_2025_03_0116 | sativa | sativa | 0.998486557 | FALSE |
| ENV_2025_03_0117 | sativa | sativa | 0.998563922 | FALSE |
| ENV_2025_03_0118 | sativa | sativa | 0.998827182 | FALSE |
| ENV_2025_03_0119 | sativa | sativa | 0.999043045 | FALSE |
| ENV_2025_03_0120 | sativa | sativa | 0.998562083 | FALSE |
| ENV_2025_06_0017 | sativa | sativa | 0.994796387 | FALSE |
| ENV_2025_06_0018 | sativa | sativa | 0.967482481 | FALSE |
| ENV_2025_06_0019 | sativa | sativa | 0.974359961 | FALSE |
| ENV_2025_06_0020 | sativa | sativa | 0.978754459 | FALSE |
| ENV_2025_06_0021 | sativa | sativa | 0.982283152 | FALSE |
| ENV_2025_06_0022 | sativa | sativa | 0.974105194 | FALSE |
| ENV_2025_06_0023 | sativa | sativa | 0.994284679 | FALSE |
| ENV_2025_06_0024 | sativa | sativa | 0.995000397 | FALSE |
| ENV_2025_03_0284 | sativa | sativa | 0.999199847 | FALSE |
| ENV_2025_03_0285 | sativa | sativa | 0.999061369 | FALSE |
| ENV_2025_03_0017 | sativa | sativa | 0.850032492 | TRUE |
| ENV_2025_03_0286 | sativa | sativa | 0.998967096 | FALSE |
| ENV_2025_03_0018 | sativa | sativa | 0.999394341 | FALSE |
| ENV_2025_03_0019 | sativa | sativa | 0.998950972 | FALSE |
| ENV_2025_03_0287 | sativa | sativa | 0.999265646 | FALSE |
| ENV_2025_03_0288 | sativa | sativa | 0.999244545 | FALSE |
| ENV_2025_03_0332 | sativa | sativa | 0.998380973 | FALSE |
| ENV_2025_03_0020 | sativa | sativa | 0.998710092 | FALSE |
| ENV_2025_03_0333 | sativa | sativa | 0.995997914 | FALSE |
| ENV_2025_03_0465 | sativa | sativa | 0.995572113 | FALSE |
| ENV_2025_03_0466 | sativa | falcata | 0.99999998 | FALSE |
| ENV_2025_03_0021 | sativa | sativa | 0.999216631 | FALSE |
| ENV_2025_03_0022 | sativa | sativa | 0.999593655 | FALSE |
| ENV_2025_03_0023 | sativa | sativa | 0.999744226 | FALSE |
| ENV_2025_03_0024 | sativa | sativa | 0.999732962 | FALSE |
| ENV_2025_03_0121 | sativa | sativa | 0.99913104 | FALSE |
| ENV_2025_03_0122 | sativa | sativa | 0.999417046 | FALSE |
| ENV_2025_03_0123 | sativa | sativa | 0.999525888 | FALSE |
| ENV_2025_03_0124 | sativa | sativa | 0.999001088 | FALSE |
| ENV_2025_03_0125 | sativa | sativa | 0.999195483 | FALSE |
| ENV_2025_03_0126 | sativa | sativa | 0.999231413 | FALSE |
| ENV_2025_03_0128 | sativa | sativa | 0.999428506 | FALSE |
| ENV_2025_03_0025 | sativa | sativa | 0.99972035 | FALSE |
| ENV_2025_03_0026 | sativa | sativa | 0.999406941 | FALSE |
| ENV_2025_03_0027 | sativa | sativa | 0.999700507 | FALSE |
| ENV_2025_03_0028 | sativa | sativa | 0.99966148 | FALSE |
| ENV_2025_03_0029 | sativa | sativa | 0.998996939 | FALSE |
| ENV_2025_03_0030 | sativa | sativa | 0.999526856 | FALSE |
| ENV_2025_03_0031 | sativa | sativa | 0.999274926 | FALSE |
| ENV_2025_03_0032 | sativa | sativa | 0.999560207 | FALSE |
| ENV_2025_03_0401 | sativa | sativa | 0.999752402 | FALSE |
| ENV_2025_03_0402 | sativa | sativa | 0.999681332 | FALSE |
| ENV_2025_03_0403 | sativa | sativa | 0.99939733 | FALSE |

| code | taxon_passport | taxon_dapc | maximum_membership_probalility | ambiguous |
|---|---|---|---|---|
| ENV_2025_03_0404 | sativa | sativa | 0.999514211 | FALSE |
| ENV_2025_03_0405 | sativa | sativa | 0.999809856 | FALSE |
| ENV_2025_03_0406 | sativa | sativa | 0.998702383 | FALSE |
| ENV_2025_03_0407 | sativa | sativa | 0.998383349 | FALSE |
| ENV_2025_03_0408 | sativa | sativa | 0.998494111 | FALSE |
| ENV_2025_06_0025 | sativa | sativa | 0.996816667 | FALSE |
| ENV_2025_06_0026 | sativa | sativa | 0.995360977 | FALSE |
| ENV_2025_06_0027 | sativa | sativa | 0.997669787 | FALSE |
| ENV_2025_06_0028 | sativa | sativa | 0.999582829 | FALSE |
| ENV_2025_06_0029 | sativa | sativa | 0.996527497 | FALSE |
| ENV_2025_06_0030 | sativa | sativa | 0.993423161 | FALSE |
| ENV_2025_06_0031 | sativa | sativa | 0.996522469 | FALSE |
| ENV_2025_03_0305 | sativa | sativa | 0.999724132 | FALSE |
| ENV_2025_03_0306 | sativa | sativa | 0.997967497 | FALSE |
| ENV_2025_03_0307 | sativa | sativa | 0.998829726 | FALSE |
| ENV_2025_03_0308 | sativa | sativa | 0.998734047 | FALSE |
| ENV_2025_03_0309 | sativa | sativa | 0.999561987 | FALSE |
| ENV_2025_03_0310 | sativa | sativa | 0.999573847 | FALSE |
| ENV_2025_03_0311 | sativa | sativa | 0.999691521 | FALSE |
| ENV_2025_03_0312 | sativa | sativa | 0.999658805 | FALSE |
| ENV_2025_03_0497 | sativa | sativa | 0.999320824 | FALSE |
| ENV_2025_03_0498 | sativa | sativa | 0.999794621 | FALSE |
| ENV_2025_03_0499 | sativa | sativa | 0.999397027 | FALSE |
| ENV_2025_03_0500 | sativa | sativa | 0.999559782 | FALSE |
| ENV_2025_03_0501 | sativa | sativa | 0.9997327 | FALSE |
| ENV_2025_03_0502 | sativa | sativa | 0.99966857 | FALSE |
| ENV_2025_03_0503 | sativa | sativa | 0.999729451 | FALSE |
| ENV_2025_03_0504 | sativa | sativa | 0.999604419 | FALSE |
| ENV_2025_03_0313 | sativa | sativa | 0.999607252 | FALSE |
| ENV_2025_03_0314 | sativa | sativa | 0.99968458 | FALSE |
| ENV_2025_03_0315 | sativa | sativa | 0.999020812 | FALSE |
| ENV_2025_03_0316 | sativa | sativa | 0.999039731 | FALSE |
| ENV_2025_03_0317 | sativa | sativa | 0.999363743 | FALSE |
| ENV_2025_03_0318 | sativa | sativa | 0.999340956 | FALSE |
| ENV_2025_04_0161 | varia | varia | 0.948337241 | FALSE |
| ENV_2025_04_0017 | sativa | sativa | 0.994078471 | FALSE |
| ENV_2025_04_0018 | sativa | sativa | 0.997970342 | FALSE |
| ENV_2025_04_0019 | falcata | falcata | 0.799983997 | TRUE |
| ENV_2025_04_0658 | sativa | sativa | 0.998883485 | FALSE |
| ENV_2025_04_0659 | sativa | sativa | 0.94454963 | FALSE |
| ENV_2025_04_0162 | falcata | falcata | 0.983854536 | FALSE |
| ENV_2025_04_0660 | sativa | sativa | 0.996541325 | FALSE |
| ENV_2025_04_0201 | caerulea | caerulea | 1 | FALSE |
| ENV_2025_04_0663 | sativa | sativa | 0.997672876 | FALSE |
| ENV_2025_04_0664 | sativa | sativa | 0.989703038 | FALSE |
| ENV_2025_04_0761 | sativa | sativa | 0.985611137 | FALSE |
| ENV_2025_04_0021 | sativa | sativa | 0.798932304 | TRUE |
| ENV_2025_04_0762 | sativa | sativa | 0.997908937 | FALSE |
| ENV_2025_04_0763 | sativa | sativa | 0.997819721 | FALSE |
| ENV_2025_04_0764 | varia | sativa | 0.998906708 | FALSE |
| ENV_2025_04_0765 | sativa | sativa | 0.99850007 | FALSE |
| ENV_2025_04_0163 | varia | caerulea | 1 | FALSE |
| ENV_2025_04_0766 | sativa | sativa | 0.998655898 | FALSE |
| ENV_2025_04_0767 | sativa | sativa | 0.998952557 | FALSE |
| ENV_2025_04_0768 | sativa | sativa | 0.999281317 | FALSE |

| code | taxon_passport | taxon_dapc | maximum_membership_probalility | ambiguous |
|---|---|---|---|---|
| ENV_2025_04_0164 | sativa | sativa | 0.953927536 | FALSE |
| ENV_2025_04_0841 | sativa | sativa | 0.99813603 | FALSE |
| ENV_2025_04_0202 | sativa | sativa | 0.99255191 | FALSE |
| ENV_2025_04_0842 | sativa | sativa | 0.996548268 | FALSE |
| ENV_2025_04_0165 | falcata | falcata | 0.988054277 | FALSE |
| ENV_2025_04_0166 | falcata | falcata | 0.999763018 | FALSE |
| ENV_2025_04_0843 | sativa | sativa | 0.996888784 | FALSE |
| ENV_2025_04_0203 | sativa | sativa | 0.990535297 | FALSE |
| ENV_2025_04_0844 | sativa | sativa | 0.9966573 | FALSE |
| ENV_2025_04_0022 | varia | sativa | 0.797480187 | TRUE |
| ENV_2025_04_0845 | sativa | sativa | 0.998137791 | FALSE |
| ENV_2025_04_0846 | sativa | sativa | 0.988509564 | FALSE |
| ENV_2025_04_0847 | sativa | sativa | 0.99545097 | FALSE |
| ENV_2025_04_0204 | falcata | varia | 0.970363126 | FALSE |
| ENV_2025_04_0167 | caerulea | caerulea | 0.999999996 | FALSE |
| ENV_2025_04_0205 | sativa | caerulea | 0.999997713 | FALSE |
| ENV_2025_04_0848 | sativa | sativa | 0.932206847 | FALSE |
| ENV_2025_04_0168 | falcata | falcata | 0.999999865 | FALSE |
| ENV_2025_04_0093 | sativa | sativa | 0.998433488 | FALSE |
| ENV_2025_04_0249 | sativa | sativa | 0.996077924 | FALSE |
| ENV_2025_04_0250 | sativa | sativa | 0.996168332 | FALSE |
| ENV_2025_04_0251 | falcata | falcata | 0.999999951 | FALSE |
| ENV_2025_04_0094 | sativa | sativa | 0.998364842 | FALSE |
| ENV_2025_04_0023 | sativa | sativa | 0.993512114 | FALSE |
| ENV_2025_04_0403 | sativa | sativa | 0.994439833 | FALSE |
| ENV_2025_04_0404 | sativa | sativa | 0.994498374 | FALSE |
| ENV_2025_04_0252 | falcata | falcata | 0.999988182 | FALSE |
| ENV_2025_04_0405 | varia | sativa | 0.997632963 | FALSE |
| ENV_2025_04_0253 | varia | varia | 0.954616531 | FALSE |
| ENV_2025_04_0407 | sativa | sativa | 0.996564658 | FALSE |
| ENV_2025_04_0206 | falcata | falcata | 0.900239207 | FALSE |
| ENV_2025_04_0024 | sativa | sativa | 0.985570694 | FALSE |
| ENV_2025_04_0121 | varia | sativa | 0.932146547 | FALSE |
| ENV_2025_04_0122 | varia | sativa | 0.809695794 | TRUE |
| ENV_2025_04_0408 | sativa | sativa | 0.998135499 | FALSE |
| ENV_2025_04_0254 | caerulea | varia | 0.95708817 | FALSE |
| ENV_2025_04_0305 | varia | sativa | 0.994639793 | FALSE |
| ENV_2025_04_0306 | sativa | sativa | 0.926855872 | FALSE |
| ENV_2025_04_0307 | sativa | sativa | 0.997183651 | FALSE |
| ENV_2025_04_0123 | sativa | sativa | 0.998084993 | FALSE |
| ENV_2025_04_0308 | sativa | sativa | 0.99819743 | FALSE |
| ENV_2025_04_0124 | varia | sativa | 0.944045277 | FALSE |
| ENV_2025_04_0310 | sativa | sativa | 0.905223636 | FALSE |
| ENV_2025_04_0207 | varia | varia | 0.956621747 | FALSE |
| ENV_2025_04_0089 | falcata | falcata | 0.992718366 | FALSE |
| ENV_2025_04_0049 | sativa | sativa | 0.99824086 | FALSE |
| ENV_2025_04_0311 | caerulea | sativa | 0.996633535 | FALSE |
| ENV_2025_04_0329 | caerulea | sativa | 0.842169433 | TRUE |
| ENV_2025_04_0330 | falcata | falcata | 0.999994449 | FALSE |
| ENV_2025_04_0377 | caerulea | caerulea | 0.997599377 | FALSE |
| ENV_2025_04_0126 | falcata | falcata | 0.98044308 | FALSE |
| ENV_2025_04_0312 | sativa | sativa | 0.997828646 | FALSE |
| ENV_2025_04_0617 | sativa | sativa | 0.997701992 | FALSE |
| ENV_2025_04_0378 | caerulea | caerulea | 1 | FALSE |
| ENV_2025_04_0618 | sativa | sativa | 0.994602665 | FALSE |

| code | taxon_passport | taxon_dapc | maximum_membership_probalility | ambiguous |
|---|---|---|---|---|
| ENV_2025_04_0050 | sativa | sativa | 0.997175045 | FALSE |
| ENV_2025_04_0379 | caerulea | caerulea | 1 | FALSE |
| ENV_2025_04_0619 | sativa | sativa | 0.995819151 | FALSE |
| ENV_2025_04_0620 | varia | sativa | 0.929027693 | FALSE |
| ENV_2025_04_0380 | falcata | falcata | 0.999934112 | FALSE |
| ENV_2025_04_0381 | varia | falcata | 0.925718282 | FALSE |
| ENV_2025_04_0051 | sativa | sativa | 0.996227622 | FALSE |
| ENV_2025_04_0382 | caerulea | caerulea | 1 | FALSE |
| ENV_2025_04_0621 | sativa | sativa | 0.990369457 | FALSE |
| ENV_2025_04_0622 | varia | sativa | 0.997158601 | FALSE |
| ENV_2025_04_0624 | varia | sativa | 0.970915798 | FALSE |
| ENV_2025_04_0127 | caerulea | caerulea | 0.999982609 | FALSE |
| ENV_2025_04_0052 | sativa | sativa | 0.996285914 | FALSE |
| ENV_2025_04_0034 | falcata | falcata | 0.813752377 | TRUE |
| ENV_2025_04_0053 | sativa | sativa | 0.996101838 | FALSE |
| ENV_2025_04_0383 | varia | varia | 0.72135277 | TRUE |
| ENV_2025_04_0035 | sativa | sativa | 0.996522903 | FALSE |
| ENV_2025_04_0385 | varia | varia | 0.847753321 | TRUE |
| ENV_2025_04_0128 | falcata | falcata | 0.964601342 | FALSE |
| ENV_2025_04_0332 | caerulea | caerulea | 1 | FALSE |
| ENV_2025_04_0036 | sativa | sativa | 0.996357578 | FALSE |
| ENV_2025_04_0037 | sativa | sativa | 0.950532948 | FALSE |
| ENV_2025_04_0054 | sativa | sativa | 0.997273264 | FALSE |
| ENV_2025_04_0387 | caerulea | caerulea | 1 | FALSE |
| ENV_2025_04_0055 | sativa | sativa | 0.995668717 | FALSE |
| ENV_2025_04_0388 | falcata | falcata | 0.999999892 | FALSE |
| ENV_2025_04_0390 | falcata | falcata | 0.999917811 | FALSE |
| ENV_2025_04_0056 | sativa | sativa | 0.997219401 | FALSE |
| ENV_2025_04_0039 | varia | sativa | 0.906245922 | FALSE |
| ENV_2025_04_0392 | varia | varia | 0.748536918 | TRUE |
| ENV_2025_04_0040 | sativa | sativa | 0.996718999 | FALSE |
| ENV_2025_04_0137 | sativa | sativa | 0.990415202 | FALSE |
| ENV_2025_04_0138 | sativa | sativa | 0.99666065 | FALSE |
| ENV_2025_04_0095 | varia | varia | 0.997606292 | FALSE |
| ENV_2025_04_0154 | varia | sativa | 0.990604264 | FALSE |
| ENV_2025_04_0139 | varia | varia | 0.494390166 | TRUE |
| ENV_2025_04_0096 | varia | varia | 0.632536862 | TRUE |
| ENV_2025_04_0155 | sativa | sativa | 0.996461029 | FALSE |
| ENV_2025_04_0140 | varia | sativa | 0.988991898 | FALSE |
| ENV_2025_04_0156 | varia | sativa | 0.997186699 | FALSE |
| ENV_2025_04_0209 | sativa | sativa | 0.66776745 | TRUE |
| ENV_2025_04_0157 | sativa | sativa | 0.99815582 | FALSE |
| ENV_2025_04_0563 | caerulea | varia | 0.622237657 | TRUE |
| ENV_2025_04_0564 | varia | varia | 0.989003384 | FALSE |
| ENV_2025_04_0158 | sativa | sativa | 0.920072359 | FALSE |
| ENV_2025_04_0565 | varia | varia | 0.618197716 | TRUE |
| ENV_2025_04_0159 | sativa | sativa | 0.998477406 | FALSE |
| ENV_2025_04_0160 | sativa | sativa | 0.997537768 | FALSE |
| ENV_2025_04_0241 | sativa | sativa | 0.992824053 | FALSE |
| ENV_2025_04_0567 | varia | falcata | 0.993692743 | FALSE |
| ENV_2025_04_0568 | varia | sativa | 0.955995629 | FALSE |
| ENV_2025_04_0593 | caerulea | caerulea | 1 | FALSE |
| ENV_2025_04_0594 | sativa | caerulea | 1 | FALSE |
| ENV_2025_04_0595 | falcata | varia | 0.660269611 | TRUE |
| ENV_2025_04_0596 | caerulea | caerulea | 1 | FALSE |

| code | taxon_passport | taxon_dapc | maximum_membership_probalility | ambiguous |
|---|---|---|---|---|
| ENV_2025_04_0242 | sativa | sativa | 0.996931863 | FALSE |
| ENV_2025_04_0597 | varia | caerulea | 1 | FALSE |
| ENV_2025_04_0141 | falcata | falcata | 0.983432307 | FALSE |
| ENV_2025_04_0243 | sativa | sativa | 0.992696302 | FALSE |
| ENV_2025_04_0142 | sativa | sativa | 0.998746486 | FALSE |
| ENV_2025_04_0598 | varia | varia | 0.998833851 | FALSE |
| ENV_2025_04_0210 | sativa | sativa | 0.996508985 | FALSE |
| ENV_2025_04_0211 | sativa | sativa | 0.995095782 | FALSE |
| ENV_2025_04_0333 | varia | falcata | 0.82742387 | TRUE |
| ENV_2025_04_0143 | sativa | sativa | 0.998021793 | FALSE |
| ENV_2025_04_0212 | sativa | sativa | 0.996520377 | FALSE |
| ENV_2025_04_0144 | sativa | sativa | 0.997647861 | FALSE |
| ENV_2025_04_0334 | falcata | falcata | 0.805153918 | TRUE |
| ENV_2025_04_0599 | falcata | falcata | 0.97871375 | FALSE |
| ENV_2025_04_0225 | sativa | sativa | 0.996229197 | FALSE |
| ENV_2025_04_0214 | sativa | sativa | 0.99713198 | FALSE |
| ENV_2025_04_0600 | caerulea | caerulea | 1 | FALSE |
| ENV_2025_04_0215 | varia | varia | 0.960715777 | FALSE |
| ENV_2025_04_0216 | sativa | sativa | 0.997988196 | FALSE |
| ENV_2025_04_0337 | sativa | sativa | 0.925981975 | FALSE |
| ENV_2025_04_0338 | sativa | sativa | 0.995429529 | FALSE |
| ENV_2025_04_0339 | varia | sativa | 0.996398305 | FALSE |
| ENV_2025_04_0697 | caerulea | caerulea | 1 | FALSE |
| ENV_2025_04_0340 | sativa | sativa | 0.996339489 | FALSE |
| ENV_2025_04_0227 | sativa | sativa | 0.996764459 | FALSE |
| ENV_2025_04_0698 | falcata | falcata | 0.993295885 | FALSE |
| ENV_2025_04_0341 | falcata | sativa | 0.969830593 | FALSE |
| ENV_2025_04_0342 | sativa | sativa | 0.975780398 | FALSE |
| ENV_2025_04_0343 | sativa | sativa | 0.978580909 | FALSE |
| ENV_2025_04_0699 | caerulea | caerulea | 1 | FALSE |
| ENV_2025_04_0344 | sativa | sativa | 0.994056038 | FALSE |
| ENV_2025_04_0228 | varia | sativa | 0.889536054 | TRUE |
| ENV_2025_04_0244 | sativa | sativa | 0.996348786 | FALSE |
| ENV_2025_04_0702 | falcata | falcata | 0.998440585 | FALSE |
| ENV_2025_04_0230 | falcata | varia | 0.959747191 | FALSE |
| ENV_2025_04_0703 | caerulea | caerulea | 1 | FALSE |
| ENV_2025_04_0335 | falcata | varia | 0.556338662 | TRUE |
| ENV_2025_04_0704 | falcata | falcata | 0.999986661 | FALSE |
| ENV_2025_04_0231 | sativa | sativa | 0.99751069 | FALSE |
| ENV_2025_04_0232 | sativa | sativa | 0.890015628 | TRUE |
| ENV_2025_04_0433 | falcata | falcata | 0.945093929 | FALSE |
| ENV_2025_04_0353 | sativa | sativa | 0.995829617 | FALSE |
| ENV_2025_04_0354 | sativa | sativa | 0.99753953 | FALSE |
| ENV_2025_04_0777 | caerulea | caerulea | 1 | FALSE |
| ENV_2025_04_0778 | varia | caerulea | 0.999846157 | FALSE |
| ENV_2025_04_0779 | varia | varia | 0.817502421 | TRUE |
| ENV_2025_04_0355 | falcata | falcata | 0.697015811 | TRUE |
| ENV_2025_04_0356 | sativa | sativa | 0.997245507 | FALSE |
| ENV_2025_04_0780 | caerulea | varia | 0.999768923 | FALSE |
| ENV_2025_04_0357 | sativa | sativa | 0.996400857 | FALSE |
| ENV_2025_04_0358 | sativa | sativa | 0.914421457 | FALSE |
| ENV_2025_04_0359 | falcata | sativa | 0.798180108 | TRUE |
| ENV_2025_04_0360 | sativa | sativa | 0.997992908 | FALSE |
| ENV_2025_04_0781 | varia | varia | 0.971892374 | FALSE |
| ENV_2025_04_0246 | sativa | sativa | 0.982156864 | FALSE |

| code | taxon_passport | taxon_dapc | maximum_membership_probalility | ambiguous |
| --- | --- | --- | --- | --- |
| ENV_2025_04_0247 | sativa | sativa | 0.991571236 | FALSE |
| ENV_2025_04_0248 | sativa | sativa | 0.992609253 | FALSE |
| ENV_2025_04_0458 | varia | varia | 0.645341661 | TRUE |
| ENV_2025_04_0782 | varia | falcata | 0.938342915 | FALSE |
| ENV_2025_04_0459 | varia | varia | 0.970298475 | FALSE |
| ENV_2025_04_0783 | caerulea | varia | 0.981570804 | FALSE |
| ENV_2025_04_0370 | sativa | sativa | 0.99730598 | FALSE |
| ENV_2025_04_0371 | sativa | sativa | 0.966053768 | FALSE |
| ENV_2025_04_0372 | sativa | sativa | 0.997009706 | FALSE |
| ENV_2025_04_0785 | caerulea | caerulea | 0.999998461 | FALSE |
| ENV_2025_04_0373 | sativa | sativa | 0.997907354 | FALSE |
| ENV_2025_04_0374 | sativa | sativa | 0.997428393 | FALSE |
| ENV_2025_04_0786 | caerulea | caerulea | 1 | FALSE |
| ENV_2025_04_0460 | sativa | sativa | 0.997601079 | FALSE |
| ENV_2025_04_0521 | falcata | sativa | 0.761112983 | TRUE |
| ENV_2025_04_0787 | caerulea | caerulea | 1 | FALSE |
| ENV_2025_04_0788 | varia | varia | 0.948386971 | FALSE |
| ENV_2025_04_0522 | falcata | varia | 0.689073342 | TRUE |
| ENV_2025_04_0789 | caerulea | caerulea | 1 | FALSE |
| ENV_2025_04_0463 | sativa | sativa | 0.988864481 | FALSE |
| ENV_2025_04_0523 | caerulea | sativa | 0.993792156 | FALSE |
| ENV_2025_04_0437 | falcata | varia | 0.982385778 | FALSE |
| ENV_2025_04_0537 | sativa | sativa | 0.999068408 | FALSE |
| ENV_2025_04_0538 | caerulea | sativa | 0.99076609 | FALSE |
| ENV_2025_04_0524 | sativa | sativa | 0.99256286 | FALSE |
| ENV_2025_04_0375 | sativa | sativa | 0.997900161 | FALSE |
| ENV_2025_04_0540 | sativa | sativa | 0.998613554 | FALSE |
| ENV_2025_04_0541 | sativa | sativa | 0.998366845 | FALSE |
| ENV_2025_04_0542 | sativa | sativa | 0.998188195 | FALSE |
| ENV_2025_04_0525 | caerulea | sativa | 0.959876694 | FALSE |
| ENV_2025_04_0543 | sativa | sativa | 0.997943504 | FALSE |
| ENV_2025_04_0544 | sativa | sativa | 0.998876082 | FALSE |
| ENV_2025_04_0513 | sativa | sativa | 0.99574431 | FALSE |
| ENV_2025_04_0665 | varia | sativa | 0.994091778 | FALSE |
| ENV_2025_04_0666 | sativa | sativa | 0.99807006 | FALSE |
| ENV_2025_04_0791 | caerulea | caerulea | 1 | FALSE |
| ENV_2025_04_0667 | varia | sativa | 0.658150824 | TRUE |
| ENV_2025_04_0668 | sativa | sativa | 0.99906281 | FALSE |
| ENV_2025_04_0669 | sativa | sativa | 0.999322187 | FALSE |
| ENV_2025_04_0792 | falcata | falcata | 0.576016584 | TRUE |
| ENV_2025_04_0526 | sativa | caerulea | 1 | FALSE |
| ENV_2025_04_0670 | sativa | sativa | 0.997308908 | FALSE |
| ENV_2025_04_0671 | sativa | sativa | 0.998114885 | FALSE |
| ENV_2025_04_0672 | sativa | sativa | 0.995823575 | FALSE |
| ENV_2025_04_0673 | sativa | sativa | 0.998681636 | FALSE |
| ENV_2025_04_0527 | caerulea | caerulea | 1 | FALSE |
| ENV_2025_04_0528 | varia | varia | 0.955950798 | FALSE |
| ENV_2025_04_0649 | sativa | sativa | 0.997283714 | FALSE |
| ENV_2025_04_0650 | varia | varia | 0.575176425 | TRUE |
| ENV_2025_04_0517 | caerulea | caerulea | 1 | FALSE |
| ENV_2025_04_0271 | caerulea | caerulea | 1 | FALSE |
| ENV_2025_04_0651 | caerulea | caerulea | 1 | FALSE |
| ENV_2025_04_0678 | varia | sativa | 0.983431207 | FALSE |
| ENV_2025_04_0679 | sativa | sativa | 0.998182891 | FALSE |
| ENV_2025_04_0680 | varia | sativa | 0.993984884 | FALSE |

| code | taxon_passport | taxon_dapc | maximum_membership_probalility | ambiguous |
|---|---|---|---|---|
| ENV_2025_04_0849 | sativa | sativa | 0.910562962 | FALSE |
| ENV_2025_04_0850 | sativa | sativa | 0.989931002 | FALSE |
| ENV_2025_04_0851 | sativa | sativa | 0.998872002 | FALSE |
| ENV_2025_04_0852 | sativa | sativa | 0.99575683 | FALSE |
| ENV_2025_04_0853 | sativa | sativa | 0.999224351 | FALSE |
| ENV_2025_04_0652 | falcata | sativa | 0.684628952 | TRUE |
| ENV_2025_04_0065 | varia | varia | 0.963474372 | FALSE |
| ENV_2025_04_0266 | sativa | sativa | 0.996374208 | FALSE |
| ENV_2025_04_0066 | caerulea | caerulea | 1 | FALSE |
| ENV_2025_04_0654 | varia | sativa | 0.970363486 | FALSE |
| ENV_2025_04_0067 | sativa | sativa | 0.874730473 | TRUE |
| ENV_2025_04_0655 | falcata | varia | 0.606733039 | TRUE |
| ENV_2025_04_0520 | falcata | falcata | 0.999961264 | FALSE |
| ENV_2025_04_0656 | sativa | sativa | 0.993570192 | FALSE |
| ENV_2025_04_0641 | falcata | falcata | 0.556495442 | TRUE |
| ENV_2025_04_0753 | sativa | sativa | 0.996530168 | FALSE |
| ENV_2025_04_0068 | caerulea | caerulea | 1 | FALSE |
| ENV_2025_04_0755 | sativa | sativa | 0.997652543 | FALSE |
| ENV_2025_04_0756 | sativa | sativa | 0.998151919 | FALSE |
| ENV_2025_04_0642 | caerulea | caerulea | 0.999998443 | FALSE |
| ENV_2025_04_0758 | sativa | sativa | 0.999108468 | FALSE |
| ENV_2025_04_0760 | sativa | sativa | 0.908699069 | FALSE |
| ENV_2025_04_0643 | sativa | sativa | 0.990218099 | FALSE |
| ENV_2025_04_0833 | sativa | sativa | 0.967103071 | FALSE |
| ENV_2025_04_0834 | sativa | sativa | 0.995056403 | FALSE |
| ENV_2025_04_0854 | sativa | sativa | 0.998958977 | FALSE |
| ENV_2025_04_0855 | sativa | sativa | 0.997733838 | FALSE |
| ENV_2025_04_0856 | sativa | sativa | 0.997446212 | FALSE |
| ENV_2025_04_0071 | caerulea | caerulea | 1 | FALSE |
| ENV_2025_04_0072 | caerulea | caerulea | 1 | FALSE |
| ENV_2025_04_0836 | sativa | sativa | 0.996539475 | FALSE |
| ENV_2025_04_0169 | caerulea | caerulea | 1 | FALSE |
| ENV_2025_04_0838 | sativa | caerulea | 1 | FALSE |
| ENV_2025_04_0839 | sativa | sativa | 0.997484825 | FALSE |
| ENV_2025_04_0170 | sativa | varia | 0.621593296 | TRUE |
| ENV_2025_04_0171 | caerulea | caerulea | 1 | FALSE |
| ENV_2025_04_0486 | varia | varia | 0.56661637 | TRUE |
| ENV_2025_04_0297 | sativa | sativa | 0.996687178 | FALSE |
| ENV_2025_04_0298 | falcata | falcata | 0.992439347 | FALSE |
| ENV_2025_04_0376 | sativa | sativa | 0.997211842 | FALSE |
| ENV_2025_04_0299 | sativa | sativa | 0.820388171 | TRUE |
| ENV_2025_04_0488 | varia | sativa | 0.996763761 | FALSE |
| ENV_2025_04_0609 | sativa | sativa | 0.994261403 | FALSE |
| ENV_2025_04_0172 | caerulea | varia | 0.999913468 | FALSE |
| ENV_2025_04_0300 | falcata | falcata | 0.999999923 | FALSE |
| ENV_2025_04_0610 | sativa | sativa | 0.997553765 | FALSE |
| ENV_2025_04_0173 | caerulea | caerulea | 1 | FALSE |
| ENV_2025_04_0301 | varia | sativa | 0.56409091 | TRUE |
| ENV_2025_04_0612 | sativa | sativa | 0.997410654 | FALSE |
| ENV_2025_04_0613 | sativa | sativa | 0.995940097 | FALSE |
| ENV_2025_04_0302 | falcata | falcata | 0.996786785 | FALSE |
| ENV_2025_04_0614 | sativa | sativa | 0.996098967 | FALSE |
| ENV_2025_04_0615 | sativa | sativa | 0.994186937 | FALSE |
| ENV_2025_04_0304 | falcata | sativa | 0.948155548 | FALSE |
| ENV_2025_04_0616 | sativa | sativa | 0.999055837 | FALSE |

| code | taxon_passport | taxon_dapc | maximum_membership_probalility | ambiguous |
|---|---|---|---|---|
| ENV_2025_04_0644 | varia | sativa | 0.916008292 | FALSE |
| ENV_2025_04_0721 | sativa | sativa | 0.99871158 | FALSE |
| ENV_2025_04_0409 | sativa | sativa | 0.994730615 | FALSE |
| ENV_2025_04_0410 | caerulea | sativa | 0.98110837 | FALSE |
| ENV_2025_04_0722 | sativa | sativa | 0.996703536 | FALSE |
| ENV_2025_04_0411 | varia | varia | 0.951038467 | FALSE |
| ENV_2025_04_0723 | sativa | sativa | 0.998058758 | FALSE |
| ENV_2025_04_0724 | varia | sativa | 0.998608666 | FALSE |
| ENV_2025_04_0725 | sativa | sativa | 0.99847551 | FALSE |
| ENV_2025_04_0412 | varia | falcata | 0.916059182 | FALSE |
| ENV_2025_04_0726 | sativa | sativa | 0.96300899 | FALSE |
| ENV_2025_04_0413 | caerulea | caerulea | 1 | FALSE |
| ENV_2025_04_0727 | sativa | sativa | 0.996650801 | FALSE |
| ENV_2025_04_0728 | sativa | sativa | 0.998094876 | FALSE |
| ENV_2025_04_0414 | caerulea | caerulea | 1 | FALSE |
| ENV_2025_04_0048 | sativa | sativa | 0.99721199 | FALSE |
| ENV_2025_04_0415 | varia | sativa | 0.993995998 | FALSE |
| ENV_2025_04_0416 | varia | varia | 0.973032655 | FALSE |
| ENV_2025_04_0081 | caerulea | caerulea | 1 | FALSE |
| ENV_2025_04_0473 | sativa | sativa | 0.959904304 | FALSE |
| ENV_2025_04_0082 | falcata | falcata | 0.90072128 | FALSE |
| ENV_2025_04_0083 | falcata | falcata | 0.677492606 | TRUE |
| ENV_2025_04_0084 | sativa | sativa | 0.998174305 | FALSE |
| ENV_2025_04_0042 | varia | sativa | 0.974571292 | FALSE |
| ENV_2025_04_0043 | sativa | sativa | 0.997904773 | FALSE |
| ENV_2025_04_0044 | sativa | sativa | 0.998446331 | FALSE |
| ENV_2025_04_0045 | sativa | sativa | 0.997225593 | FALSE |
| ENV_2025_04_0046 | sativa | sativa | 0.995713317 | FALSE |
| ENV_2025_04_0175 | varia | varia | 0.938829543 | FALSE |
| ENV_2025_04_0047 | sativa | sativa | 0.960761225 | FALSE |
| ENV_2025_04_0041 | sativa | sativa | 0.999213129 | FALSE |
| ENV_2025_04_0145 | varia | varia | 0.610490832 | TRUE |
| ENV_2025_04_0146 | sativa | sativa | 0.996027345 | FALSE |
| ENV_2025_04_0085 | sativa | sativa | 0.842995858 | TRUE |
| ENV_2025_04_0147 | sativa | sativa | 0.994141673 | FALSE |
| ENV_2025_04_0148 | sativa | sativa | 0.99648824 | FALSE |
| ENV_2025_04_0746 | varia | falcata | 0.987018185 | FALSE |
| ENV_2025_04_0151 | sativa | sativa | 0.997163217 | FALSE |
| ENV_2025_04_0086 | sativa | sativa | 0.995963719 | FALSE |
| ENV_2025_04_0087 | caerulea | sativa | 0.995611238 | FALSE |
| ENV_2025_04_0152 | varia | sativa | 0.529502783 | TRUE |
| ENV_2025_04_0233 | sativa | sativa | 0.997841661 | FALSE |
| ENV_2025_04_0234 | sativa | sativa | 0.997286269 | FALSE |
| ENV_2025_04_0088 | sativa | sativa | 0.997305399 | FALSE |
| ENV_2025_04_0025 | sativa | sativa | 0.995133414 | FALSE |
| ENV_2025_04_0176 | falcata | falcata | 0.536915991 | TRUE |
| ENV_2025_04_0257 | varia | varia | 0.953075085 | FALSE |
| ENV_2025_04_0258 | varia | varia | 0.735292493 | TRUE |
| ENV_2025_04_0235 | sativa | sativa | 0.996851863 | FALSE |
| ENV_2025_04_0259 | falcata | varia | 0.5581153 | TRUE |
| ENV_2025_04_0236 | varia | sativa | 0.956640176 | FALSE |
| ENV_2025_04_0027 | sativa | sativa | 0.959760858 | FALSE |
| ENV_2025_04_0028 | sativa | sativa | 0.99748631 | FALSE |
| ENV_2025_04_0029 | sativa | sativa | 0.998093844 | FALSE |
| ENV_2025_04_0237 | varia | sativa | 0.990621638 | FALSE |

| code | taxon_passport | taxon_dapc | maximum_membership_probalility | ambiguous |
| --- | --- | --- | --- | --- |
| ENV_2025_04_0238 | sativa | sativa | 0.998840093 | FALSE |
| ENV_2025_04_0030 | sativa | sativa | 0.99715114 | FALSE |
| ENV_2025_04_0749 | sativa | sativa | 0.997261627 | FALSE |
| ENV_2025_04_0239 | sativa | sativa | 0.997239186 | FALSE |
| ENV_2025_04_0240 | sativa | sativa | 0.998295792 | FALSE |
| ENV_2025_04_0361 | sativa | varia | 0.517519325 | TRUE |
| ENV_2025_04_0362 | falcata | falcata | 0.986392361 | FALSE |
| ENV_2025_04_0363 | sativa | sativa | 0.993183137 | FALSE |
| ENV_2025_04_0365 | sativa | sativa | 0.998680177 | FALSE |
| ENV_2025_04_0031 | caerulea | caerulea | 1 | FALSE |
| ENV_2025_04_0032 | sativa | sativa | 0.997381448 | FALSE |
| ENV_2025_04_0751 | falcata | sativa | 0.700392359 | TRUE |
| ENV_2025_04_0366 | sativa | sativa | 0.995166991 | FALSE |
| ENV_2025_04_0129 | sativa | sativa | 0.998170582 | FALSE |
| ENV_2025_04_0130 | varia | falcata | 0.742857367 | TRUE |
| ENV_2025_04_0131 | sativa | sativa | 0.99834681 | FALSE |
| ENV_2025_04_0132 | varia | varia | 0.999732686 | FALSE |
| ENV_2025_04_0367 | varia | sativa | 0.779415606 | TRUE |
| ENV_2025_04_0368 | varia | sativa | 0.99331583 | FALSE |
| ENV_2025_04_0465 | sativa | sativa | 0.988434383 | FALSE |
| ENV_2025_04_0133 | varia | varia | 0.906078357 | FALSE |
| ENV_2025_04_0466 | sativa | sativa | 0.953613193 | FALSE |
| ENV_2025_04_0467 | sativa | sativa | 0.992022005 | FALSE |
| ENV_2025_04_0468 | sativa | sativa | 0.998295708 | FALSE |
| ENV_2025_04_0134 | sativa | sativa | 0.965908169 | FALSE |
| ENV_2025_04_0469 | sativa | sativa | 0.995537238 | FALSE |
| ENV_2025_04_0470 | sativa | sativa | 0.975381597 | FALSE |
| ENV_2025_04_0135 | caerulea | caerulea | 0.99999999 | FALSE |
| ENV_2025_04_0471 | sativa | sativa | 0.963126433 | FALSE |
| ENV_2025_04_0472 | sativa | sativa | 0.994554523 | FALSE |
| ENV_2025_04_0545 | sativa | sativa | 0.998410498 | FALSE |
| ENV_2025_04_0136 | sativa | sativa | 0.914118547 | FALSE |
| ENV_2025_04_0260 | caerulea | caerulea | 1 | FALSE |
| ENV_2025_04_0217 | caerulea | sativa | 0.986213271 | FALSE |
| ENV_2025_04_0218 | sativa | sativa | 0.993964348 | FALSE |
| ENV_2025_04_0261 | varia | varia | 0.998611189 | FALSE |
| ENV_2025_04_0262 | caerulea | caerulea | 1 | FALSE |
| ENV_2025_04_0220 | sativa | sativa | 0.998211257 | FALSE |
| ENV_2025_04_0221 | falcata | sativa | 0.710801882 | TRUE |
| ENV_2025_04_0222 | falcata | varia | 0.700847311 | TRUE |
| ENV_2025_04_0547 | sativa | sativa | 0.999298204 | FALSE |
| ENV_2025_04_0548 | varia | sativa | 0.826498995 | TRUE |
| ENV_2025_04_0223 | varia | varia | 0.558071746 | TRUE |
| ENV_2025_04_0475 | sativa | sativa | 0.997338573 | FALSE |
| ENV_2025_04_0549 | sativa | sativa | 0.971565823 | FALSE |
| ENV_2025_04_0224 | varia | sativa | 0.880683406 | TRUE |
| ENV_2025_04_0091 | caerulea | caerulea | 1 | FALSE |
| ENV_2025_04_0550 | sativa | sativa | 0.999503938 | FALSE |
| ENV_2025_04_0345 | sativa | sativa | 0.972785436 | FALSE |
| ENV_2025_04_0346 | sativa | sativa | 0.996295691 | FALSE |
| ENV_2025_04_0347 | sativa | sativa | 0.703057891 | TRUE |
| ENV_2025_04_0348 | caerulea | sativa | 0.997385653 | FALSE |
| ENV_2025_04_0552 | sativa | sativa | 0.999098685 | FALSE |
| ENV_2025_04_0577 | sativa | sativa | 0.996171771 | FALSE |
| ENV_2025_04_0349 | varia | sativa | 0.905914637 | FALSE |

| code | taxon_passport | taxon_dapc | maximum_membership_probalility | ambiguous |
|---|---|---|---|---|
| ENV_2025_04_0578 | sativa | sativa | 0.859559974 | TRUE |
| ENV_2025_04_0350 | caerulea | caerulea | 1 | FALSE |
| ENV_2025_04_0579 | sativa | sativa | 0.995153593 | FALSE |
| ENV_2025_04_0580 | sativa | sativa | 0.994138152 | FALSE |
| ENV_2025_04_0581 | sativa | sativa | 0.974668228 | FALSE |
| ENV_2025_04_0582 | falcata | sativa | 0.779274091 | TRUE |
| ENV_2025_04_0097 | sativa | sativa | 0.994692424 | FALSE |
| ENV_2025_04_0352 | varia | varia | 0.704640066 | TRUE |
| ENV_2025_04_0098 | sativa | sativa | 0.995135729 | FALSE |
| ENV_2025_04_0092 | falcata | falcata | 0.997278636 | FALSE |
| ENV_2025_04_0451 | sativa | sativa | 0.997234404 | FALSE |
| ENV_2025_04_0291 | varia | falcata | 0.856183352 | TRUE |
| ENV_2025_04_0688 | sativa | sativa | 0.998989019 | FALSE |
| ENV_2025_04_0292 | sativa | caerulea | 1 | FALSE |
| ENV_2025_04_0453 | sativa | sativa | 0.996160103 | FALSE |
| ENV_2025_04_0857 | sativa | sativa | 0.998216554 | FALSE |
| ENV_2025_04_0454 | sativa | sativa | 0.996410239 | FALSE |
| ENV_2025_04_0859 | varia | sativa | 0.995352037 | FALSE |
| ENV_2025_04_0293 | sativa | sativa | 0.542014084 | TRUE |
| ENV_2025_04_0860 | varia | sativa | 0.994851549 | FALSE |
| ENV_2025_04_0861 | sativa | sativa | 0.997452621 | FALSE |
| ENV_2025_04_0862 | sativa | sativa | 0.982768519 | FALSE |
| ENV_2025_04_0456 | falcata | falcata | 0.999908821 | FALSE |
| ENV_2025_04_0529 | varia | varia | 0.951103204 | FALSE |
| ENV_2025_04_0828 | varia | falcata | 0.993370302 | FALSE |
| ENV_2025_04_0476 | sativa | sativa | 0.997563258 | FALSE |
| ENV_2025_04_0295 | caerulea | caerulea | 1 | FALSE |
| ENV_2025_04_0296 | falcata | falcata | 0.999999804 | FALSE |
| ENV_2025_04_0863 | varia | varia | 0.58748564 | TRUE |
| ENV_2025_04_0864 | varia | sativa | 0.967445096 | FALSE |
| ENV_2025_04_0601 | varia | falcata | 0.999988126 | FALSE |
| ENV_2025_04_0602 | varia | sativa | 0.990294957 | FALSE |
| ENV_2025_04_0829 | varia | varia | 0.885061864 | TRUE |
| ENV_2025_04_0603 | sativa | sativa | 0.996202068 | FALSE |
| ENV_2025_04_0604 | varia | sativa | 0.97519217 | FALSE |
| ENV_2025_04_0605 | varia | varia | 0.895827518 | TRUE |
| ENV_2025_04_0606 | sativa | sativa | 0.994142894 | FALSE |
| ENV_2025_04_0608 | sativa | sativa | 0.988728582 | FALSE |
| ENV_2025_04_0530 | varia | falcata | 0.90195468 | FALSE |
| ENV_2025_04_0713 | sativa | sativa | 0.994787749 | FALSE |
| ENV_2025_04_0714 | varia | sativa | 0.732203207 | TRUE |
| ENV_2025_04_0531 | caerulea | caerulea | 1 | FALSE |
| ENV_2025_04_0715 | sativa | sativa | 0.997942129 | FALSE |
| ENV_2025_04_0394 | caerulea | caerulea | 1 | FALSE |
| ENV_2025_04_0716 | sativa | sativa | 0.998715536 | FALSE |
| ENV_2025_04_0717 | sativa | sativa | 0.997301299 | FALSE |
| ENV_2025_04_0718 | varia | falcata | 0.969620136 | FALSE |
| ENV_2025_04_0719 | falcata | falcata | 0.99963572 | FALSE |
| ENV_2025_04_0477 | sativa | sativa | 0.997199728 | FALSE |
| ENV_2025_04_0720 | falcata | varia | 0.598654942 | TRUE |
| ENV_2025_04_0532 | varia | varia | 0.828126368 | TRUE |
| ENV_2025_04_0104 | sativa | sativa | 0.97861577 | FALSE |
| ENV_2025_04_0801 | sativa | sativa | 0.995869094 | FALSE |
| ENV_2025_04_0802 | sativa | sativa | 0.996451983 | FALSE |
| ENV_2025_04_0803 | sativa | sativa | 0.998546526 | FALSE |

| code | taxon_passport | taxon_dapc | maximum_membership_probalility | ambiguous |
|---|---|---|---|---|
| ENV_2025_04_0533 | sativa | caerulea | 0.999999904 | FALSE |
| ENV_2025_04_0534 | sativa | sativa | 0.999098522 | FALSE |
| ENV_2025_04_0804 | varia | sativa | 0.998527569 | FALSE |
| ENV_2025_04_0805 | sativa | sativa | 0.988711493 | FALSE |
| ENV_2025_04_0480 | sativa | sativa | 0.996992765 | FALSE |
| ENV_2025_04_0806 | varia | falcata | 0.954919712 | FALSE |
| ENV_2025_04_0535 | varia | varia | 0.97225334 | FALSE |
| ENV_2025_04_0807 | sativa | sativa | 0.996558189 | FALSE |
| ENV_2025_04_0808 | sativa | sativa | 0.962545341 | FALSE |
| ENV_2025_04_0536 | varia | falcata | 0.993805509 | FALSE |
| ENV_2025_04_0397 | sativa | sativa | 0.99818833 | FALSE |
| ENV_2025_04_0398 | sativa | sativa | 0.994984216 | FALSE |
| ENV_2025_04_0553 | sativa | sativa | 0.998322503 | FALSE |
| ENV_2025_04_0554 | sativa | sativa | 0.994609933 | FALSE |
| ENV_2025_04_0555 | sativa | sativa | 0.998203789 | FALSE |
| ENV_2025_04_0556 | sativa | sativa | 0.995030457 | FALSE |
| ENV_2025_04_0557 | sativa | sativa | 0.998524255 | FALSE |
| ENV_2025_04_0657 | falcata | falcata | 0.999961402 | FALSE |
| ENV_2025_04_0558 | falcata | falcata | 0.986564252 | FALSE |
| ENV_2025_04_0559 | sativa | sativa | 0.935326971 | FALSE |
| ENV_2025_04_0590 | sativa | sativa | 0.995693502 | FALSE |
| ENV_2025_04_0591 | sativa | sativa | 0.995432262 | FALSE |
| ENV_2025_04_0592 | varia | sativa | 0.994943004 | FALSE |
| ENV_2025_04_0832 | sativa | sativa | 0.995778499 | FALSE |
| ENV_2025_04_0101 | sativa | sativa | 0.99549154 | FALSE |
| ENV_2025_04_0102 | falcata | varia | 0.933785143 | FALSE |
| ENV_2025_04_0769 | sativa | caerulea | 0.999424881 | FALSE |
| ENV_2025_04_0770 | varia | varia | 0.97502944 | FALSE |
| ENV_2025_04_0771 | caerulea | caerulea | 1 | FALSE |
| ENV_2025_04_0772 | sativa | falcata | 0.653940651 | TRUE |
| ENV_2025_04_0773 | falcata | falcata | 0.999869604 | FALSE |
| ENV_2025_04_0774 | falcata | falcata | 0.99737736 | FALSE |
| ENV_2025_04_0775 | falcata | falcata | 0.995234572 | FALSE |
| ENV_2025_04_0776 | falcata | falcata | 0.994959179 | FALSE |
| ENV_2025_04_0705 | falcata | falcata | 0.99999975 | FALSE |
| ENV_2025_04_0706 | falcata | falcata | 0.999982963 | FALSE |
| ENV_2025_04_0707 | falcata | falcata | 0.999999973 | FALSE |
| ENV_2025_04_0708 | falcata | falcata | 0.999997759 | FALSE |
| ENV_2025_04_0709 | sativa | sativa | 0.998051089 | FALSE |
| ENV_2025_04_0710 | sativa | sativa | 0.996818215 | FALSE |
| ENV_2025_04_0711 | sativa | caerulea | 1 | FALSE |
| ENV_2025_04_0712 | sativa | sativa | 0.991454489 | FALSE |
| ENV_2025_04_0793 | sativa | sativa | 0.92652384 | FALSE |
| ENV_2025_04_0794 | sativa | sativa | 0.998676376 | FALSE |
| ENV_2025_04_0795 | sativa | sativa | 0.998811126 | FALSE |
| ENV_2025_04_0796 | sativa | varia | 0.645673322 | TRUE |
| ENV_2025_04_0800 | varia | falcata | 0.910746168 | FALSE |
| ENV_2025_04_0569 | varia | falcata | 0.992137573 | FALSE |
| ENV_2025_04_0570 | sativa | sativa | 0.997663363 | FALSE |
| EUC_MS_001 | sativa | sativa | 0.999693102 | FALSE |
| EUC_MS_002 | sativa | sativa | 0.999614158 | FALSE |
| EUC_MS_003 | sativa | sativa | 0.999557301 | FALSE |
| EUC_MS_004 | sativa | sativa | 0.999664293 | FALSE |
| EUC_MS_006 | sativa | sativa | 0.999552594 | FALSE |
| EUC_MS_007 | sativa | sativa | 0.999699367 | FALSE |

| code | taxon_passport | taxon_dapc | maximum_membership_probalility | ambiguous |
|---|---|---|---|---|
| EUC_MS_0008 | sativa | sativa | 0.998988829 | FALSE |
| EUC_MS_009 | sativa | sativa | 0.999151645 | FALSE |
| EUC_MS_010 | sativa | sativa | 0.999744921 | FALSE |
| EUC_MS_011 | sativa | sativa | 0.9991268 | FALSE |
| EUC_MS_012 | sativa | sativa | 0.999795705 | FALSE |
| EUC_MS_0013 | sativa | sativa | 0.99970411 | FALSE |
| EUC_MS_014 | sativa | sativa | 0.999723773 | FALSE |
| EUC_MS_016 | sativa | sativa | 0.999774457 | FALSE |
| EUC_MS_017 | sativa | sativa | 0.999599593 | FALSE |
| EUC_MS_018 | sativa | sativa | 0.99965394 | FALSE |
| EUC_MS_019 | sativa | sativa | 0.999629993 | FALSE |
| EUC_MS_020 | sativa | sativa | 0.999794665 | FALSE |
| EUC_MS_021 | sativa | sativa | 0.999652824 | FALSE |
| EUC_MS_022 | sativa | sativa | 0.99967908 | FALSE |
| EUC_MS_023 | sativa | sativa | 0.999750567 | FALSE |
| EUC_MS_024 | sativa | sativa | 0.998158656 | FALSE |
| EUC_MS_025 | sativa | sativa | 0.99971745 | FALSE |
| EUC_MS_026 | sativa | sativa | 0.999770523 | FALSE |
| EUC_MS_027 | sativa | sativa | 0.999721759 | FALSE |
| EUC_MS_029 | sativa | sativa | 0.999738019 | FALSE |
| EUC_MS_030 | sativa | sativa | 0.999731035 | FALSE |
| EUC_MS_031 | sativa | sativa | 0.99948672 | FALSE |
| EUC_MS_032 | sativa | sativa | 0.999716072 | FALSE |
| EUC_MS_033 | sativa | sativa | 0.999683086 | FALSE |
| EUC_MS_035 | sativa | sativa | 0.999704496 | FALSE |
| EUC_MS_036 | sativa | sativa | 0.998886051 | FALSE |
| EUC_MS_037 | sativa | sativa | 0.998696502 | FALSE |
| EUC_MS_038 | sativa | sativa | 0.999445014 | FALSE |
| EUC_MS_039 | sativa | sativa | 0.99977668 | FALSE |
| EUC_MS_040 | sativa | sativa | 0.999759643 | FALSE |
| EUC_MS_041 | sativa | sativa | 0.999731073 | FALSE |
| EUC_MS_042 | sativa | sativa | 0.999638329 | FALSE |
| EUC_MS_043 | sativa | sativa | 0.999674431 | FALSE |
| EUC_MS_044 | sativa | sativa | 0.999800659 | FALSE |
| EUC_MS_045 | sativa | sativa | 0.999726579 | FALSE |
| EUC_MS_046 | sativa | sativa | 0.999569498 | FALSE |
| EUC_MS_047 | sativa | sativa | 0.999735026 | FALSE |
| EUC_MS_048 | sativa | sativa | 0.999731855 | FALSE |
| EUC_MS_049 | sativa | sativa | 0.999676661 | FALSE |
| EUC_MS_050 | sativa | sativa | 0.999691205 | FALSE |
| EUC_MS_051 | sativa | sativa | 0.999647932 | FALSE |
| EUC_MS_052 | sativa | sativa | 0.999790433 | FALSE |
| EUC_MS_053 | sativa | sativa | 0.999840742 | FALSE |
| EUC_MS_054 | sativa | sativa | 0.997513222 | FALSE |
| EUC_MS_055 | sativa | sativa | 0.999515828 | FALSE |
| EUC_MS_0056 | sativa | sativa | 0.999486466 | FALSE |
| EUC_MS_057 | sativa | sativa | 0.999556058 | FALSE |
| EUC_MS_058 | sativa | sativa | 0.999634854 | FALSE |
| EUC_MS_059 | sativa | sativa | 0.999642602 | FALSE |
| EUC_MS_060 | sativa | sativa | 0.999733327 | FALSE |
| EUC_MS_061 | sativa | sativa | 0.999495202 | FALSE |
| EUC_MS_062 | sativa | sativa | 0.999602926 | FALSE |
| EUC_MS_063 | sativa | sativa | 0.999758344 | FALSE |
| EUC_MS_0064 | sativa | sativa | 0.999628887 | FALSE |
| EUC_MS_065 | sativa | sativa | 0.999726269 | FALSE |

| code | taxon_passport | taxon_dapc | maximum_membership_probalility | ambiguous |
|---|---|---|---|---|
| EUC_MS_066 | sativa | sativa | 0.999726328 | FALSE |
| EUC_MS_067 | sativa | sativa | 0.999767017 | FALSE |
| EUC_MS_068 | sativa | sativa | 0.999753974 | FALSE |
| EUC_MS_069 | sativa | sativa | 0.999756151 | FALSE |
| EUC_MS_070 | sativa | sativa | 0.999641152 | FALSE |
| EUC_MS_071 | sativa | sativa | 0.999717766 | FALSE |
| EUC_MS_072 | sativa | sativa | 0.999800691 | FALSE |
| EUC_MS_073 | sativa | sativa | 0.999568696 | FALSE |
| EUC_MS_074 | sativa | sativa | 0.999426795 | FALSE |
| EUC_MS_075 | sativa | sativa | 0.999522909 | FALSE |
| EUC_MS_076 | sativa | sativa | 0.999536709 | FALSE |
| EUC_MS_077 | sativa | sativa | 0.999603633 | FALSE |
| EUC_MS_078 | sativa | sativa | 0.999579718 | FALSE |
| EUC_MS_079 | sativa | sativa | 0.999523752 | FALSE |
| EUC_MS_080 | sativa | sativa | 0.999587116 | FALSE |
| EUC_MS_081 | sativa | sativa | 0.999341497 | FALSE |
| EUC_MS_082 | sativa | sativa | 0.999572634 | FALSE |
| EUC_MS_083 | sativa | sativa | 0.999380102 | FALSE |
| EUC_MS_0084 | sativa | sativa | 0.999636434 | FALSE |
| EUC_MS_085 | sativa | sativa | 0.999568384 | FALSE |
| EUC_MS_086 | sativa | sativa | 0.999174746 | FALSE |
| EUC_MS_087 | sativa | sativa | 0.999547559 | FALSE |
| EUC_MS_088 | sativa | sativa | 0.999496611 | FALSE |
| EUC_MS_089 | sativa | sativa | 0.999653708 | FALSE |
| EUC_MS_090 | sativa | sativa | 0.999622668 | FALSE |
| EUC_MS_091 | sativa | sativa | 0.999516904 | FALSE |
| EUC_MS_092 | sativa | sativa | 0.999579767 | FALSE |
| EUC_MS_093 | sativa | sativa | 0.999711854 | FALSE |
| EUC_MS_094 | sativa | sativa | 0.999464784 | FALSE |
| EUC_MS_095 | sativa | sativa | 0.999710718 | FALSE |
| EUC_MS_096 | sativa | sativa | 0.999610639 | FALSE |
| EUC_MS_097 | sativa | sativa | 0.99968028 | FALSE |
| EUC_MS_099 | sativa | sativa | 0.999736704 | FALSE |
| EUC_MS_100 | sativa | sativa | 0.999024962 | FALSE |
| EUC_MS_1009 | sativa | sativa | 0.999646953 | FALSE |
| EUC_MS_101 | sativa | sativa | 0.999373337 | FALSE |
| EUC_MS_1010 | sativa | sativa | 0.999489891 | FALSE |
| EUC_MS_1011 | sativa | sativa | 0.999507771 | FALSE |
| EUC_MS_1012 | sativa | sativa | 0.999657734 | FALSE |
| EUC_MS_1013 | sativa | sativa | 0.999680029 | FALSE |
| EUC_MS_1014 | sativa | sativa | 0.999761081 | FALSE |
| EUC_MS_1015 | sativa | sativa | 0.999690665 | FALSE |
| EUC_MS_1016 | sativa | sativa | 0.999711953 | FALSE |
| EUC_MS_1017 | sativa | sativa | 0.999691915 | FALSE |
| EUC_MS_1018 | falcata | falcata | 0.825410195 | TRUE |
| EUC_MS_1019 | falcata | falcata | 0.948744615 | FALSE |
| EUC_MS_102 | sativa | sativa | 0.998993261 | FALSE |
| EUC_MS_1023 | sativa | sativa | 0.99971991 | FALSE |
| EUC_MS_1026 | sativa | sativa | 0.999762335 | FALSE |
| EUC_MS_1027 | sativa | sativa | 0.999680792 | FALSE |
| EUC_MS_103 | sativa | sativa | 0.999476699 | FALSE |
| EUC_MS_1030 | sativa | sativa | 0.999747953 | FALSE |
| EUC_MS_1031 | sativa | sativa | 0.999802207 | FALSE |
| EUC_MS_1032 | sativa | sativa | 0.999489685 | FALSE |
| EUC_MS_1033 | sativa | sativa | 0.999852042 | FALSE |

| code | taxon_passport | taxon_dapc | maximum_membership_probalility | ambiguous |
|---|---|---|---|---|
| EUC_MS_1034 | sativa | sativa | 0.999756801 | FALSE |
| EUC_MS_1035 | sativa | sativa | 0.999668686 | FALSE |
| EUC_MS_1036 | sativa | sativa | 0.999590719 | FALSE |
| P09_EUC_MS_1067 | sativa | sativa | 0.999580755 | FALSE |
| EUC_MS_0104 | sativa | sativa | 0.999026552 | FALSE |
| EUC_MS_105 | sativa | sativa | 0.999436116 | FALSE |
| EUC_MS_106 | sativa | sativa | 0.999440922 | FALSE |
| EUC_MS_107 | sativa | sativa | 0.999322306 | FALSE |
| EUC_MS_108 | sativa | sativa | 0.999641778 | FALSE |
| EUC_MS_109 | sativa | sativa | 0.999706247 | FALSE |
| EUC_MS_0110 | sativa | sativa | 0.999574456 | FALSE |
| EUC_MS_0111 | sativa | sativa | 0.999248181 | FALSE |
| EUC_MS_112 | sativa | sativa | 0.964304646 | FALSE |
| EUC_MS_113 | sativa | sativa | 0.99967271 | FALSE |
| EUC_MS_114 | sativa | sativa | 0.999735043 | FALSE |
| EUC_MS_115 | sativa | sativa | 0.999656455 | FALSE |
| EUC_MS_116 | sativa | sativa | 0.999674609 | FALSE |
| EUC_MS_117 | sativa | sativa | 0.999620089 | FALSE |
| EUC_MS_0118 | sativa | sativa | 0.999542016 | FALSE |
| EUC_MS_119 | sativa | sativa | 0.999656141 | FALSE |
| EUC_MS_120 | sativa | sativa | 0.999759421 | FALSE |
| EUC_MS_121 | sativa | sativa | 0.999550345 | FALSE |
| EUC_MS_0122 | sativa | sativa | 0.999522066 | FALSE |
| EUC_MS_123 | sativa | sativa | 0.999690558 | FALSE |
| EUC_MS_124 | sativa | sativa | 0.999756329 | FALSE |
| EUC_MS_125 | sativa | sativa | 0.999595438 | FALSE |
| EUC_MS_0126 | sativa | sativa | 0.999615196 | FALSE |
| EUC_MS_127 | sativa | sativa | 0.99957056 | FALSE |
| EUC_MS_128 | sativa | sativa | 0.999602046 | FALSE |
| EUC_MS_129 | sativa | sativa | 0.999506117 | FALSE |
| EUC_MS_130 | sativa | sativa | 0.999613112 | FALSE |
| EUC_MS_131 | sativa | sativa | 0.999499367 | FALSE |
| EUC_MS_132 | sativa | sativa | 0.999603829 | FALSE |
| EUC_MS_0133 | sativa | sativa | 0.999238619 | FALSE |
| EUC_MS_134 | sativa | sativa | 0.999500541 | FALSE |
| EUC_MS_135 | sativa | sativa | 0.999528349 | FALSE |
| EUC_MS_136 | sativa | sativa | 0.999749859 | FALSE |
| EUC_MS_137 | sativa | sativa | 0.999601234 | FALSE |
| EUC_MS_138 | sativa | sativa | 0.99950525 | FALSE |
| EUC_MS_139 | sativa | sativa | 0.999710734 | FALSE |
| EUC_MS_140 | sativa | sativa | 0.999773592 | FALSE |
| EUC_MS_141 | sativa | sativa | 0.999859 | FALSE |
| EUC_MS_142 | sativa | sativa | 0.999689203 | FALSE |
| EUC_MS_143 | sativa | sativa | 0.999824011 | FALSE |
| EUC_MS_144 | sativa | sativa | 0.99973765 | FALSE |
| EUC_MS_145 | sativa | sativa | 0.999362216 | FALSE |
| EUC_MS_146 | sativa | sativa | 0.999498242 | FALSE |
| EUC_MS_147 | sativa | sativa | 0.999528526 | FALSE |
| EUC_MS_148 | sativa | sativa | 0.999695342 | FALSE |
| EUC_MS_149 | sativa | sativa | 0.999057626 | FALSE |
| EUC_MS_150 | sativa | sativa | 0.999747972 | FALSE |
| EUC_MS_151 | sativa | sativa | 0.999196957 | FALSE |
| EUC_MS_0152 | sativa | sativa | 0.998902165 | FALSE |
| EUC_MS_153 | sativa | sativa | 0.99952056 | FALSE |
| EUC_MS_154 | sativa | sativa | 0.99937577 | FALSE |

| code | taxon_passport | taxon_dapc | maximum_membership_probalility | ambiguous |
|---|---|---|---|---|
| EUC_MS_155 | sativa | sativa | 0.999442684 | FALSE |
| EUC_MS_156 | sativa | sativa | 0.999256 | FALSE |
| EUC_MS_157 | sativa | sativa | 0.997642546 | FALSE |
| EUC_MS_158 | sativa | sativa | 0.997105007 | FALSE |
| EUC_MS_159 | sativa | sativa | 0.99947863 | FALSE |
| EUC_MS_160 | sativa | sativa | 0.999579852 | FALSE |
| EUC_MS_161 | sativa | sativa | 0.999500971 | FALSE |
| EUC_MS_0162 | sativa | sativa | 0.999592724 | FALSE |
| EUC_MS_163 | sativa | sativa | 0.999682309 | FALSE |
| EUC_MS_164 | sativa | sativa | 0.999650922 | FALSE |
| EUC_MS_165 | sativa | sativa | 0.999491231 | FALSE |
| EUC_MS_166 | sativa | sativa | 0.999782929 | FALSE |
| EUC_MS_167 | sativa | sativa | 0.999617021 | FALSE |
| EUC_MS_168 | sativa | sativa | 0.999776556 | FALSE |
| EUC_MS_169 | sativa | sativa | 0.999511833 | FALSE |
| EUC_MS_170 | sativa | sativa | 0.999470266 | FALSE |
| EUC_MS_171 | sativa | sativa | 0.999814278 | FALSE |
| EUC_MS_172 | sativa | sativa | 0.999692886 | FALSE |
| EUC_MS_173 | sativa | sativa | 0.999781498 | FALSE |
| EUC_MS_174 | sativa | sativa | 0.999370569 | FALSE |
| EUC_MS_175 | sativa | sativa | 0.999726824 | FALSE |
| EUC_MS_176 | sativa | sativa | 0.999585935 | FALSE |
| EUC_MS_177 | sativa | sativa | 0.999179502 | FALSE |
| EUC_MS_178 | sativa | sativa | 0.999475744 | FALSE |
| EUC_MS_179 | sativa | sativa | 0.999550438 | FALSE |
| EUC_MS_180 | sativa | sativa | 0.999715078 | FALSE |
| EUC_MS_181 | sativa | sativa | 0.999638402 | FALSE |
| EUC_MS_182 | sativa | sativa | 0.999668623 | FALSE |
| EUC_MS_183 | sativa | sativa | 0.998620255 | FALSE |
| EUC_MS_184 | sativa | sativa | 0.999254058 | FALSE |
| EUC_MS_185 | sativa | sativa | 0.999351984 | FALSE |
| EUC_MS_186 | sativa | sativa | 0.999124863 | FALSE |
| EUC_MS_187 | sativa | sativa | 0.999398156 | FALSE |
| EUC_MS_188 | sativa | sativa | 0.999530333 | FALSE |
| EUC_MS_189 | sativa | sativa | 0.999537542 | FALSE |
| EUC_MS_190 | sativa | sativa | 0.999503026 | FALSE |
| EUC_MS_191 | sativa | sativa | 0.999445253 | FALSE |
| EUC_MS_192 | sativa | sativa | 0.999393762 | FALSE |
| EUC_MS_193 | sativa | sativa | 0.999523817 | FALSE |
| EUC_MS_194 | sativa | sativa | 0.999531195 | FALSE |
| EUC_MS_195 | sativa | sativa | 0.999503963 | FALSE |
| EUC_MS_196 | sativa | sativa | 0.999222689 | FALSE |
| EUC_MS_197 | sativa | sativa | 0.998985963 | FALSE |
| EUC_MS_198 | sativa | sativa | 0.999437685 | FALSE |
| EUC_MS_199 | sativa | sativa | 0.999488033 | FALSE |
| EUC_MS_200 | sativa | sativa | 0.999606817 | FALSE |
| EUC_MS_201 | sativa | sativa | 0.999555516 | FALSE |
| EUC_MS_202 | sativa | sativa | 0.999650444 | FALSE |
| EUC_MS_203 | sativa | sativa | 0.999728461 | FALSE |
| EUC_MS_204 | sativa | sativa | 0.999773188 | FALSE |
| EUC_MS_205 | sativa | sativa | 0.999587933 | FALSE |
| EUC_MS_206 | sativa | sativa | 0.999394426 | FALSE |
| EUC_MS_208 | sativa | sativa | 0.999016879 | FALSE |
| EUC_MS_209 | sativa | sativa | 0.999699196 | FALSE |
| EUC_MS_210 | sativa | sativa | 0.999751509 | FALSE |

| code | taxon_passport | taxon_dapc | maximum_membership_probalility | ambiguous |
| --- | --- | --- | --- | --- |
| EUC_MS_211 | sativa | sativa | 0.999653236 | FALSE |
| EUC_MS_212 | sativa | sativa | 0.99958817 | FALSE |
| EUC_MS_214 | sativa | sativa | 0.999032482 | FALSE |
| EUC_MS_215 | sativa | sativa | 0.999630522 | FALSE |
| EUC_MS_216 | sativa | sativa | 0.999550444 | FALSE |
| EUC_MS_217 | sativa | sativa | 0.999727958 | FALSE |
| EUC_MS_218 | sativa | sativa | 0.999705477 | FALSE |
| EUC_MS_219 | sativa | falcata | 0.865216529 | TRUE |
| EUC_MS_2191 | sativa | sativa | 0.999485164 | FALSE |
| EUC_MS_2192 | sativa | sativa | 0.998756243 | FALSE |
| EUC_MS_2193 | sativa | sativa | 0.999652512 | FALSE |
| EUC_MS_2194 | sativa | sativa | 0.999031942 | FALSE |
| EUC_MS_2195 | sativa | sativa | 0.99969946 | FALSE |
| EUC_MS_2196 | sativa | sativa | 0.99949197 | FALSE |
| EUC_MS_2197 | sativa | sativa | 0.999581607 | FALSE |
| EUC_MS_2198 | sativa | sativa | 0.999654276 | FALSE |
| EUC_MS_2199 | sativa | sativa | 0.999590922 | FALSE |
| EUC_MS_220 | sativa | sativa | 0.998300088 | FALSE |
| EUC_MS_2200 | sativa | sativa | 0.998964528 | FALSE |
| EUC_MS_2201 | sativa | sativa | 0.999049841 | FALSE |
| EUC_MS_2202 | sativa | sativa | 0.998836481 | FALSE |
| EUC_MS_2203 | sativa | sativa | 0.999526779 | FALSE |
| EUC_MS_2204 | sativa | sativa | 0.999656132 | FALSE |
| EUC_MS_2205 | sativa | sativa | 0.999300337 | FALSE |
| EUC_MS_2206 | sativa | sativa | 0.998307833 | FALSE |
| EUC_MS_2207 | sativa | sativa | 0.999023063 | FALSE |
| EUC_MS_2208 | sativa | sativa | 0.999516863 | FALSE |
| EUC_MS_2209 | sativa | sativa | 0.99957464 | FALSE |
| EUC_MS_221 | sativa | sativa | 0.999727393 | FALSE |
| EUC_MS_2210 | sativa | sativa | 0.999327547 | FALSE |
| EUC_MS_2211 | sativa | sativa | 0.998868189 | FALSE |
| EUC_MS_2212 | sativa | sativa | 0.999284228 | FALSE |
| EUC_MS_2213 | sativa | sativa | 0.999587509 | FALSE |
| EUC_MS_2214 | sativa | sativa | 0.999621079 | FALSE |
| EUC_MS_2215 | sativa | sativa | 0.999527534 | FALSE |
| EUC_MS_2216 | sativa | sativa | 0.999067501 | FALSE |
| EUC_MS_2217 | sativa | sativa | 0.999644121 | FALSE |
| EUC_MS_2218 | sativa | sativa | 0.997407574 | FALSE |
| EUC_MS_2219 | sativa | sativa | 0.999663989 | FALSE |
| EUC_MS_222 | sativa | sativa | 0.999712121 | FALSE |
| EUC_MS_2220 | sativa | sativa | 0.999691749 | FALSE |
| EUC_MS_2221 | sativa | sativa | 0.999145811 | FALSE |
| EUC_MS_2222 | sativa | sativa | 0.998015453 | FALSE |
| EUC_MS_2223 | sativa | sativa | 0.989320149 | FALSE |
| EUC_MS_2224 | sativa | sativa | 0.999248216 | FALSE |
| EUC_MS_2225 | sativa | sativa | 0.993572736 | FALSE |
| EUC_MS_2226 | sativa | sativa | 0.992154705 | FALSE |
| EUC_MS_2228 | sativa | sativa | 0.994385663 | FALSE |
| EUC_MS_2229 | sativa | sativa | 0.98620975 | FALSE |
| EUC_MS_223 | sativa | sativa | 0.999716551 | FALSE |
| EUC_MS_2230 | sativa | sativa | 0.99965257 | FALSE |
| EUC_MS_2231 | sativa | sativa | 0.999683875 | FALSE |
| EUC_MS_2232 | sativa | sativa | 0.999042543 | FALSE |
| EUC_MS_2233 | sativa | sativa | 0.999010661 | FALSE |
| EUC_MS_2234 | sativa | sativa | 0.99896074 | FALSE |

| code | taxon_passport | taxon_dapc | maximum_membership_probalility | ambiguous |
| --- | --- | --- | --- | --- |
| EUC_MS_2235 | sativa | sativa | 0.999600726 | FALSE |
| EUC_MS_2236 | sativa | sativa | 0.999581443 | FALSE |
| EUC_MS_2237 | sativa | sativa | 0.996606514 | FALSE |
| EUC_MS_2238 | sativa | sativa | 0.999340458 | FALSE |
| EUC_MS_2239 | sativa | sativa | 0.997166441 | FALSE |
| EUC_MS_224 | sativa | sativa | 0.99970924 | FALSE |
| EUC_MS_2240 | sativa | sativa | 0.999301058 | FALSE |
| EUC_MS_225 | sativa | sativa | 0.999637892 | FALSE |
| EUC_MS_226 | sativa | sativa | 0.999629214 | FALSE |
| EUC_MS_227 | sativa | sativa | 0.999625032 | FALSE |
| EUC_MS_228 | sativa | sativa | 0.999767164 | FALSE |
| EUC_MS_229 | sativa | sativa | 0.999597109 | FALSE |
| EUC_MS_230 | sativa | sativa | 0.9988286 | FALSE |
| EUC_MS_231 | sativa | sativa | 0.999608469 | FALSE |
| EUC_MS_232 | sativa | sativa | 0.999727329 | FALSE |
| EUC_MS_233 | sativa | sativa | 0.999516547 | FALSE |
| EUC_MS_234 | sativa | sativa | 0.999665078 | FALSE |
| EUC_MS_235 | sativa | sativa | 0.999602278 | FALSE |
| EUC_MS_236 | sativa | sativa | 0.99942376 | FALSE |
| EUC_MS_237 | sativa | sativa | 0.999528722 | FALSE |
| EUC_MS_238 | sativa | sativa | 0.999618489 | FALSE |
| EUC_MS_239 | sativa | sativa | 0.999607392 | FALSE |
| EUC_MS_240 | sativa | sativa | 0.999651573 | FALSE |
| EUC_MS_241 | sativa | sativa | 0.999696725 | FALSE |
| EUC_MS_242 | sativa | sativa | 0.880263433 | TRUE |
| EUC_MS_243 | sativa | sativa | 0.999662943 | FALSE |
| EUC_MS_244 | sativa | sativa | 0.999794801 | FALSE |
| EUC_MS_245 | sativa | sativa | 0.999709122 | FALSE |
| EUC_MS_246 | sativa | sativa | 0.999783151 | FALSE |
| EUC_MS_247 | sativa | sativa | 0.999467652 | FALSE |
| EUC_MS_248 | sativa | sativa | 0.99871654 | FALSE |
| EUC_MS_249 | sativa | sativa | 0.999551541 | FALSE |
| EUC_MS_250 | sativa | sativa | 0.999137638 | FALSE |
| EUC_MS_251 | sativa | sativa | 0.99776795 | FALSE |
| EUC_MS_0252 | sativa | sativa | 0.999009143 | FALSE |
| EUC_MS_253 | sativa | sativa | 0.999009721 | FALSE |
| EUC_MS_254 | sativa | sativa | 0.998369516 | FALSE |
| EUC_MS_255 | sativa | sativa | 0.999659324 | FALSE |
| EUC_MS_256 | sativa | sativa | 0.999696921 | FALSE |
| EUC_MS_0257 | sativa | sativa | 0.999574605 | FALSE |
| EUC_MS_258 | sativa | sativa | 0.999739963 | FALSE |
| EUC_MS_2581 | sativa | sativa | 0.999551626 | FALSE |
| EUC_MS_2582 | sativa | sativa | 0.999634413 | FALSE |
| EUC_MS_2583 | sativa | sativa | 0.998294859 | FALSE |
| EUC_MS_2584 | sativa | sativa | 0.999541813 | FALSE |
| EUC_MS_2585 | sativa | sativa | 0.872377566 | TRUE |
| EUC_MS_2586 | sativa | falcata | 0.999559774 | FALSE |
| EUC_MS_2587 | sativa | falcata | 0.996594741 | FALSE |
| EUC_MS_2588 | sativa | sativa | 0.999105217 | FALSE |
| EUC_MS_2589 | sativa | sativa | 0.999393872 | FALSE |
| EUC_MS_259 | sativa | sativa | 0.99954418 | FALSE |
| EUC_MS_2590 | sativa | sativa | 0.999087012 | FALSE |
| EUC_MS_2591 | sativa | sativa | 0.99939437 | FALSE |
| EUC_MS_2592 | sativa | sativa | 0.999365334 | FALSE |
| EUC_MS_2593 | sativa | sativa | 0.999510895 | FALSE |

| code | taxon_passport | taxon_dapc | maximum_membership_probalility | ambiguous |
|---|---|---|---|---|
| EUC_MS_2594 | sativa | sativa | 0.998955894 | FALSE |
| EUC_MS_2595 | sativa | sativa | 0.999297084 | FALSE |
| EUC_MS_2596 | sativa | sativa | 0.999409824 | FALSE |
| EUC_MS_2597 | sativa | sativa | 0.999898964 | FALSE |
| EUC_MS_2598 | sativa | sativa | 0.999613008 | FALSE |
| EUC_MS_2599 | sativa | sativa | 0.99954686 | FALSE |
| EUC_MS_260 | sativa | sativa | 0.999658411 | FALSE |
| EUC_MS_2600 | sativa | sativa | 0.999670248 | FALSE |
| EUC_MS_2601 | sativa | sativa | 0.999319317 | FALSE |
| EUC_MS_2602 | sativa | sativa | 0.999427859 | FALSE |
| EUC_MS_2603 | sativa | sativa | 0.999638012 | FALSE |
| EUC_MS_2604 | sativa | sativa | 0.999543642 | FALSE |
| EUC_MS_2605 | sativa | sativa | 0.999604325 | FALSE |
| EUC_MS_2606 | sativa | sativa | 0.998833201 | FALSE |
| EUC_MS_2607 | sativa | sativa | 0.999555245 | FALSE |
| EUC_MS_2608 | sativa | sativa | 0.999560443 | FALSE |
| EUC_MS_261 | sativa | sativa | 0.999522087 | FALSE |
| EUC_MS_262 | sativa | sativa | 0.999426094 | FALSE |
| EUC_MS_263 | sativa | sativa | 0.999541313 | FALSE |
| EUC_MS_264 | sativa | sativa | 0.999392187 | FALSE |
| EUC_MS_265 | sativa | sativa | 0.999291965 | FALSE |
| EUC_MS_266 | sativa | sativa | 0.999535574 | FALSE |
| EUC_MS_267 | sativa | sativa | 0.999623555 | FALSE |
| EUC_MS_268 | sativa | sativa | 0.999656823 | FALSE |
| EUC_MS_269 | sativa | sativa | 0.999663227 | FALSE |
| EUC_MS_270 | sativa | sativa | 0.998573872 | FALSE |
| EUC_MS_0271 | sativa | sativa | 0.999324999 | FALSE |
| EUC_MS_272 | sativa | sativa | 0.999355885 | FALSE |
| EUC_MS_273 | sativa | sativa | 0.999608076 | FALSE |
| EUC_MS_274 | sativa | sativa | 0.999739192 | FALSE |
| EUC_MS_275 | sativa | sativa | 0.999369175 | FALSE |
| EUC_MS_276 | sativa | sativa | 0.999598519 | FALSE |
| EUC_MS_277 | sativa | sativa | 0.999638735 | FALSE |
| EUC_MS_278 | sativa | sativa | 0.999518351 | FALSE |
| EUC_MS_279 | sativa | sativa | 0.999750848 | FALSE |
| EUC_MS_280 | sativa | sativa | 0.999666687 | FALSE |
| EUC_MS_281 | sativa | sativa | 0.999489887 | FALSE |
| EUC_MS_282 | sativa | sativa | 0.998425836 | FALSE |
| EUC_MS_283 | sativa | sativa | 0.998711891 | FALSE |
| EUC_MS_284 | sativa | sativa | 0.987124123 | FALSE |
| EUC_MS_285 | sativa | sativa | 0.983750501 | FALSE |
| EUC_MS_286 | sativa | sativa | 0.983965728 | FALSE |
| EUC_MS_287 | sativa | sativa | 0.990561465 | FALSE |
| EUC_MS_288 | sativa | sativa | 0.974162392 | FALSE |
| EUC_MS_289 | sativa | sativa | 0.993026119 | FALSE |
| EUC_MS_290 | sativa | sativa | 0.996974737 | FALSE |
| EUC_MS_291 | sativa | sativa | 0.989189998 | FALSE |
| EUC_MS_292 | sativa | sativa | 0.979073921 | FALSE |
| EUC_MS_293 | sativa | sativa | 0.999459414 | FALSE |
| EUC_MS_294 | sativa | sativa | 0.998656502 | FALSE |
| EUC_MS_295 | sativa | sativa | 0.995956286 | FALSE |
| EUC_MS_296 | sativa | sativa | 0.995731763 | FALSE |
| EUC_MS_297 | sativa | sativa | 0.994255835 | FALSE |
| EUC_MS_298 | sativa | sativa | 0.996864185 | FALSE |
| EUC_MS_299 | sativa | sativa | 0.994708229 | FALSE |

| code | taxon_passport | taxon_dapc | maximum_membership_probalility | ambiguous |
| --- | --- | --- | --- | --- |
| EUC_MS_300 | sativa | sativa | 0.991201676 | FALSE |
| EUC_MS_301 | sativa | sativa | 0.99970076 | FALSE |
| EUC_MS_302 | sativa | sativa | 0.999639783 | FALSE |
| EUC_MS_303 | sativa | sativa | 0.999483944 | FALSE |
| EUC_MS_304 | sativa | sativa | 0.99948863 | FALSE |
| EUC_MS_305 | sativa | sativa | 0.999859505 | FALSE |
| EUC_MS_306 | sativa | sativa | 0.999755675 | FALSE |
| EUC_MS_307 | sativa | sativa | 0.999856419 | FALSE |
| EUC_MS_311 | sativa | sativa | 0.999773674 | FALSE |
| EUC_MS_0312 | sativa | sativa | 0.99750379 | FALSE |
| EUC_MS_313 | sativa | sativa | 0.999102313 | FALSE |
| EUC_MS_314 | sativa | sativa | 0.999469419 | FALSE |
| EUC_MS_315 | sativa | sativa | 0.99888552 | FALSE |
| EUC_MS_316 | sativa | sativa | 0.999758559 | FALSE |
| EUC_MS_317 | sativa | sativa | 0.999665514 | FALSE |
| EUC_MS_318 | sativa | sativa | 0.999657225 | FALSE |
| EUC_MS_319 | sativa | sativa | 0.999782699 | FALSE |
| EUC_MS_320 | sativa | sativa | 0.999740856 | FALSE |
| EUC_MS_321 | sativa | sativa | 0.999703254 | FALSE |
| EUC_MS_322 | sativa | sativa | 0.999561156 | FALSE |
| EUC_MS_323 | sativa | sativa | 0.999509601 | FALSE |
| EUC_MS_324 | sativa | sativa | 0.999531272 | FALSE |
| EUC_MS_325 | sativa | sativa | 0.999895151 | FALSE |
| EUC_MS_326 | sativa | sativa | 0.999765518 | FALSE |
| EUC_MS_327 | sativa | sativa | 0.999806549 | FALSE |
| EUC_MS_328 | sativa | sativa | 0.999849173 | FALSE |
| EUC_MS_329 | sativa | sativa | 0.999434184 | FALSE |
| EUC_MS_330 | sativa | sativa | 0.999333845 | FALSE |
| EUC_MS_331 | sativa | sativa | 0.999681356 | FALSE |
| EUC_MS_332 | sativa | sativa | 0.999668135 | FALSE |
| EUC_MS_333 | sativa | sativa | 0.999675062 | FALSE |
| EUC_MS_334 | sativa | sativa | 0.999740543 | FALSE |
| EUC_MS_335 | sativa | sativa | 0.999697623 | FALSE |
| EUC_MS_336 | sativa | sativa | 0.999698648 | FALSE |
| EUC_MS_337 | sativa | sativa | 0.999559301 | FALSE |
| EUC_MS_338 | sativa | sativa | 0.999689435 | FALSE |
| EUC_MS_339 | sativa | sativa | 0.999505558 | FALSE |
| EUC_MS_340 | sativa | sativa | 0.999882293 | FALSE |
| EUC_MS_341 | sativa | sativa | 0.99941839 | FALSE |
| EUC_MS_342 | sativa | sativa | 0.999581383 | FALSE |
| EUC_MS_343 | sativa | sativa | 0.996642634 | FALSE |
| EUC_MS_344 | sativa | sativa | 0.999130797 | FALSE |
| EUC_MS_345 | sativa | sativa | 0.999281691 | FALSE |
| EUC_MS_0346 | sativa | sativa | 0.997308173 | FALSE |
| EUC_MS_347 | sativa | sativa | 0.999088008 | FALSE |
| EUC_MS_348 | sativa | sativa | 0.998968865 | FALSE |
| EUC_MS_349 | sativa | sativa | 0.998638292 | FALSE |
| EUC_MS_350 | sativa | sativa | 0.999488744 | FALSE |
| EUC_MS_351 | sativa | sativa | 0.999547618 | FALSE |
| EUC_MS_352 | sativa | sativa | 0.999536152 | FALSE |
| EUC_MS_354 | sativa | sativa | 0.999534945 | FALSE |
| EUC_MS_355 | sativa | sativa | 0.999690697 | FALSE |
| EUC_MS_356 | sativa | sativa | 0.999656983 | FALSE |
| EUC_MS_357 | sativa | sativa | 0.99973261 | FALSE |
| EUC_MS_358 | sativa | sativa | 0.999713431 | FALSE |

| code | taxon_passport | taxon_dapc | maximum_membership_probalility | ambiguous |
|---|---|---|---|---|
| EUC_MS_359 | sativa | sativa | 0.999722454 | FALSE |
| EUC_MS_360 | sativa | sativa | 0.99967515 | FALSE |
| EUC_MS_361 | sativa | sativa | 0.999594257 | FALSE |
| EUC_MS_0362 | sativa | sativa | 0.99942962 | FALSE |
| EUC_MS_363 | sativa | sativa | 0.999651698 | FALSE |
| EUC_MS_364 | sativa | sativa | 0.999645003 | FALSE |
| EUC_MS_365 | sativa | sativa | 0.999702523 | FALSE |
| EUC_MS_366 | sativa | sativa | 0.99961515 | FALSE |
| EUC_MS_367 | sativa | sativa | 0.999657437 | FALSE |
| EUC_MS_368 | sativa | sativa | 0.999486659 | FALSE |
| EUC_MS_369 | sativa | sativa | 0.999491098 | FALSE |
| EUC_MS_370 | sativa | sativa | 0.999652069 | FALSE |
| EUC_MS_371 | sativa | sativa | 0.999682381 | FALSE |
| EUC_MS_372 | sativa | sativa | 0.999330144 | FALSE |
| EUC_MS_373 | sativa | sativa | 0.999254798 | FALSE |
| EUC_MS_374 | sativa | sativa | 0.998872796 | FALSE |
| EUC_MS_375 | sativa | sativa | 0.998824972 | FALSE |
| EUC_MS_0376 | sativa | sativa | 0.998380138 | FALSE |
| EUC_MS_0377 | sativa | sativa | 0.998888181 | FALSE |
| EUC_MS_378 | sativa | sativa | 0.999396715 | FALSE |
| EUC_MS_380 | sativa | sativa | 0.999285219 | FALSE |
| EUC_MS_381 | sativa | sativa | 0.999588475 | FALSE |
| EUC_MS_0382 | sativa | sativa | 0.999666073 | FALSE |
| EUC_MS_383 | sativa | sativa | 0.9995136 | FALSE |
| EUC_MS_384 | sativa | sativa | 0.999703784 | FALSE |
| EUC_MS_0385 | sativa | sativa | 0.998967581 | FALSE |
| EUC_MS_386 | sativa | sativa | 0.999505393 | FALSE |
| EUC_MS_387 | sativa | sativa | 0.99913739 | FALSE |
| EUC_MS_388 | sativa | sativa | 0.999469929 | FALSE |
| EUC_MS_389 | sativa | sativa | 0.999292288 | FALSE |
| EUC_MS_390 | sativa | sativa | 0.999141128 | FALSE |
| EUC_MS_391 | sativa | sativa | 0.999424577 | FALSE |
| EUC_MS_392 | sativa | sativa | 0.999680259 | FALSE |
| EUC_MS_393 | sativa | sativa | 0.998688118 | FALSE |
| EUC_MS_394 | sativa | sativa | 0.999577314 | FALSE |
| EUC_MS_395 | sativa | sativa | 0.999652826 | FALSE |
| EUC_MS_396 | sativa | sativa | 0.999765217 | FALSE |
| EUC_MS_397 | sativa | sativa | 0.999824882 | FALSE |
| EUC_MS_398 | sativa | sativa | 0.99962811 | FALSE |
| EUC_MS_399 | sativa | sativa | 0.999459639 | FALSE |
| EUC_MS_400 | sativa | sativa | 0.999634765 | FALSE |
| P04_EUC_MS_1017 | sativa | sativa | 0.999691915 | FALSE |
| P04_EUC_MS_1018 | sativa | sativa | 0.999531135 | FALSE |
| P04_EUC_MS_1019 | sativa | sativa | 0.99774377 | FALSE |
| P04_EUC_MS_1023 | sativa | sativa | 0.99971991 | FALSE |
| P08_EUC_MS_1026 | sativa | sativa | 0.999762335 | FALSE |
| P08_EUC_MS_1027 | sativa | sativa | 0.999680792 | FALSE |
| P08_EUC_MS_1030 | sativa | sativa | 0.999747953 | FALSE |
| P08_EUC_MS_1031 | sativa | sativa | 0.999802207 | FALSE |
| P08_EUC_MS_1032 | sativa | sativa | 0.999489685 | FALSE |
| P04_EUC_MS_1033 | sativa | sativa | 0.999590222 | FALSE |
| P04_EUC_MS_1034 | sativa | sativa | 0.999756801 | FALSE |
| P04_EUC_MS_1035 | sativa | sativa | 0.999668686 | FALSE |
| P04_EUC_MS_1036 | sativa | sativa | 0.999590719 | FALSE |
| P04_EUC_MS_1037 | sativa | sativa | 0.999421906 | FALSE |

| code | taxon_passport | taxon_dapc | maximum_membership_probalility | ambiguous |
|---|---|---|---|---|
| P04_EUC_MS_1038 | sativa | sativa | 0.999421749 | FALSE |
| P04_EUC_MS_1039 | sativa | sativa | 0.999699607 | FALSE |
| P04_EUC_MS_1040 | sativa | sativa | 0.999299357 | FALSE |
| P08_EUC_MS_1041 | sativa | sativa | 0.999619558 | FALSE |
| P08_EUC_MS_1042 | sativa | sativa | 0.999103819 | FALSE |
| P08_EUC_MS_1043 | sativa | sativa | 0.999602858 | FALSE |
| P08_EUC_MS_1044 | sativa | sativa | 0.999579695 | FALSE |
| P08_EUC_MS_1045 | sativa | sativa | 0.999591145 | FALSE |
| P08_EUC_MS_1046 | sativa | sativa | 0.999427321 | FALSE |
| P08_EUC_MS_1047 | sativa | sativa | 0.999662181 | FALSE |
| P08_EUC_MS_1048 | sativa | sativa | 0.999693915 | FALSE |
| P04_EUC_MS_1057 | sativa | sativa | 0.999645898 | FALSE |
| P04_EUC_MS_1058 | sativa | sativa | 0.999703589 | FALSE |
| P04_EUC_MS_1059 | sativa | sativa | 0.999717073 | FALSE |
| P04_EUC_MS_1060 | sativa | sativa | 0.9996557 | FALSE |
| P04_EUC_MS_1061 | sativa | sativa | 0.999637689 | FALSE |
| P04_EUC_MS_1062 | sativa | sativa | 0.999665353 | FALSE |
| P04_EUC_MS_1063 | sativa | sativa | 0.999640571 | FALSE |
| P04_EUC_MS_1064 | sativa | sativa | 0.99961804 | FALSE |
| P10_EUC_MS_1049 | sativa | sativa | 0.999629306 | FALSE |
| P10_EUC_MS_1050 | sativa | sativa | 0.999550245 | FALSE |
| P10_EUC_MS_1051 | sativa | sativa | 0.999521256 | FALSE |
| P10_EUC_MS_1052 | sativa | sativa | 0.999488431 | FALSE |
| P10_EUC_MS_1053 | sativa | sativa | 0.9996922 | FALSE |
| P10_EUC_MS_1054 | sativa | sativa | 0.999266397 | FALSE |
| P10_EUC_MS_1055 | sativa | sativa | 0.999658404 | FALSE |
| P10_EUC_MS_1056 | sativa | sativa | 0.999650262 | FALSE |
| P09_EUC_MS_1065 | sativa | sativa | 0.999729783 | FALSE |
| P09_EUC_MS_1066 | sativa | sativa | 0.999738913 | FALSE |
| P01_EUC_MS_1021 | sativa | falcata | 0.74735415 | TRUE |
| P01_EUC_MS_1022 | sativa | falcata | 0.998173659 | FALSE |
| P01_EUC_MS_1024 | sativa | sativa | 0.999846758 | FALSE |
| P01_EUC_MS_1025 | sativa | sativa | 0.999652337 | FALSE |
| P01_EUC_MS_1034 | sativa | sativa | 0.999867425 | FALSE |
| P03_EUC_MS_1055 | sativa | sativa | 0.999612664 | FALSE |
| P06_EUC_MS_1026 | sativa | sativa | 0.99986988 | FALSE |
| P06_EUC_MS_1027 | sativa | sativa | 0.999943362 | FALSE |
| P06_EUC_MS_1029 | sativa | sativa | 0.999643305 | FALSE |
| P06_EUC_MS_1030 | sativa | sativa | 0.99972633 | FALSE |
| P06_EUC_MS_1031 | sativa | sativa | 0.999805379 | FALSE |
| P06_EUC_MS_1032 | sativa | sativa | 0.999635835 | FALSE |
| P06_EUC_MS_1033 | sativa | sativa | 0.999852042 | FALSE |
| ENV_2025_03_0471 | sativa | sativa | 0.998685908 | FALSE |
| ENV_2025_03_0472 | sativa | sativa | 0.998799707 | FALSE |
| ENV_2025_03_0089 | sativa | sativa | 0.99901541 | FALSE |
| ENV_2025_03_0090 | sativa | sativa | 0.999004636 | FALSE |
| ENV_2025_03_0091 | sativa | sativa | 0.998396599 | FALSE |
| ENV_2025_03_0334 | sativa | sativa | 0.997835195 | FALSE |
| ENV_2025_03_0335 | sativa | sativa | 0.998591603 | FALSE |
| ENV_2025_03_0336 | sativa | sativa | 0.997970136 | FALSE |
| ENV_2025_03_0137 | sativa | sativa | 0.998164066 | FALSE |
| ENV_2025_03_0138 | sativa | sativa | 0.997507989 | FALSE |
| ENV_2025_03_0139 | sativa | sativa | 0.99749866 | FALSE |
| ENV_2025_03_0140 | sativa | sativa | 0.998157363 | FALSE |
| ENV_2025_03_0141 | sativa | sativa | 0.999108998 | FALSE |

| code | taxon_passport | taxon_dapc | maximum_membership_probalility | ambiguous |
|---|---|---|---|---|
| ENV_2025_03_0142 | sativa | sativa | 0.998270125 | FALSE |
| ENV_2025_03_0143 | sativa | sativa | 0.998177645 | FALSE |
| ENV_2025_03_0144 | sativa | sativa | 0.998694942 | FALSE |
| ENV_2025_03_0521 | sativa | sativa | 0.998169117 | FALSE |
| ENV_2025_03_0522 | sativa | sativa | 0.998270747 | FALSE |
| ENV_2025_03_0523 | sativa | sativa | 0.998587558 | FALSE |
| ENV_2025_03_0524 | sativa | sativa | 0.997227126 | FALSE |
| ENV_2025_03_0525 | sativa | sativa | 0.997797757 | FALSE |
| ENV_2025_03_0526 | sativa | sativa | 0.99831891 | FALSE |
| ENV_2025_03_0527 | sativa | sativa | 0.999648379 | FALSE |
| ENV_2025_03_0528 | sativa | sativa | 0.999500909 | FALSE |
| ENV_2025_06_0033 | sativa | sativa | 0.993786622 | FALSE |
| ENV_2025_06_0034 | sativa | sativa | 0.9986418 | FALSE |
| ENV_2025_06_0035 | sativa | sativa | 0.994367398 | FALSE |
| ENV_2025_06_0036 | sativa | sativa | 0.998610073 | FALSE |
| ENV_2025_06_0037 | sativa | sativa | 0.996499339 | FALSE |
| ENV_2025_06_0038 | sativa | sativa | 0.995439569 | FALSE |
| ENV_2025_06_0039 | sativa | sativa | 0.996663215 | FALSE |
| ENV_2025_06_0040 | sativa | sativa | 0.996898233 | FALSE |
| ENV_2025_03_0425 | sativa | sativa | 0.999022309 | FALSE |
| ENV_2025_03_0426 | sativa | sativa | 0.99892144 | FALSE |
| ENV_2025_03_0427 | sativa | sativa | 0.997691504 | FALSE |
| ENV_2025_03_0428 | sativa | sativa | 0.99788219 | FALSE |
| ENV_2025_03_0429 | sativa | sativa | 0.998708795 | FALSE |
| ENV_2025_03_0430 | sativa | sativa | 0.998640044 | FALSE |
| ENV_2025_03_0431 | sativa | sativa | 0.99859699 | FALSE |
| ENV_2025_03_0432 | sativa | sativa | 0.998339366 | FALSE |
| ENV_2025_03_0513 | sativa | sativa | 0.998747039 | FALSE |
| ENV_2025_03_0467 | sativa | sativa | 0.988133667 | FALSE |
| ENV_2025_03_0514 | sativa | sativa | 0.998425732 | FALSE |
| ENV_2025_03_0515 | varia | sativa | 0.922464426 | FALSE |
| ENV_2025_03_0516 | sativa | sativa | 0.998304615 | FALSE |
| ENV_2025_03_0517 | sativa | sativa | 0.99941225 | FALSE |
| ENV_2025_03_0518 | sativa | sativa | 0.99936246 | FALSE |
| ENV_2025_03_0519 | sativa | sativa | 0.998211943 | FALSE |
| ENV_2025_03_0520 | sativa | sativa | 0.996320909 | FALSE |
| ENV_2025_03_0321 | sativa | sativa | 0.994750509 | FALSE |
| ENV_2025_03_0322 | sativa | sativa | 0.993808021 | FALSE |
| ENV_2025_03_0323 | sativa | sativa | 0.997014517 | FALSE |
| ENV_2025_03_0468 | sativa | sativa | 0.946938701 | FALSE |
| ENV_2025_03_0324 | sativa | sativa | 0.999229215 | FALSE |
| ENV_2025_03_0325 | sativa | sativa | 0.998217488 | FALSE |
| ENV_2025_03_0326 | sativa | sativa | 0.999224677 | FALSE |
| ENV_2025_03_0327 | sativa | sativa | 0.998453174 | FALSE |
| ENV_2025_03_0328 | sativa | sativa | 0.99884729 | FALSE |
| ENV_2025_03_0129 | sativa | sativa | 0.998629976 | FALSE |
| ENV_2025_03_0130 | sativa | sativa | 0.99700916 | FALSE |
| ENV_2025_03_0131 | sativa | sativa | 0.997870505 | FALSE |
| ENV_2025_03_0132 | sativa | sativa | 0.997652312 | FALSE |
| ENV_2025_03_0133 | sativa | sativa | 0.998065965 | FALSE |
| ENV_2025_03_0134 | sativa | sativa | 0.998284857 | FALSE |
| ENV_2025_03_0135 | sativa | sativa | 0.997275104 | FALSE |
| ENV_2025_03_0136 | sativa | sativa | 0.99953764 | FALSE |
| ENV_2025_03_0033 | sativa | sativa | 0.997153855 | FALSE |
| ENV_2025_03_0034 | sativa | sativa | 0.99804711 | FALSE |

| code | taxon_passport | taxon_dapc | maximum_membership_probalility | ambiguous |
|---|---|---|---|---|
| ENV_2025_03_0035 | sativa | sativa | 0.998281817 | FALSE |
| ENV_2025_03_0036 | sativa | sativa | 0.955205932 | FALSE |
| ENV_2025_03_0037 | sativa | sativa | 0.99911821 | FALSE |
| ENV_2025_03_0038 | sativa | sativa | 0.997368389 | FALSE |
| ENV_2025_03_0039 | sativa | sativa | 0.998453435 | FALSE |
| ENV_2025_03_0040 | sativa | sativa | 0.99833679 | FALSE |
| ENV_2025_06_0041 | sativa | sativa | 0.997208028 | FALSE |
| ENV_2025_06_0042 | sativa | sativa | 0.994767672 | FALSE |
| ENV_2025_06_0043 | sativa | sativa | 0.969584181 | FALSE |
| ENV_2025_06_0044 | sativa | sativa | 0.964397516 | FALSE |
| ENV_2025_06_0045 | sativa | sativa | 0.998345256 | FALSE |
| ENV_2025_06_0046 | sativa | sativa | 0.998391273 | FALSE |
| ENV_2025_03_0041 | sativa | sativa | 0.999449016 | FALSE |
| ENV_2025_03_0043 | sativa | sativa | 0.998780363 | FALSE |
| ENV_2025_03_0044 | sativa | sativa | 0.999183432 | FALSE |
| ENV_2025_03_0045 | sativa | sativa | 0.999429514 | FALSE |
| ENV_2025_03_0169 | sativa | sativa | 0.997941382 | FALSE |
| ENV_2025_03_0469 | sativa | sativa | 0.998460146 | FALSE |
| ENV_2025_03_0170 | sativa | sativa | 0.998733434 | FALSE |
| ENV_2025_03_0470 | sativa | sativa | 0.997955707 | FALSE |
| ENV_2025_03_0171 | sativa | sativa | 0.997756362 | FALSE |
| ENV_2025_03_0172 | sativa | sativa | 0.998344428 | FALSE |
| ENV_2025_03_0046 | sativa | sativa | 0.993309493 | FALSE |
| ENV_2025_03_0047 | sativa | sativa | 0.999860345 | FALSE |
| ENV_2025_03_0048 | sativa | sativa | 0.999283198 | FALSE |
| ENV_2025_03_0417 | sativa | sativa | 0.999188359 | FALSE |
| ENV_2025_03_0418 | sativa | sativa | 0.999350897 | FALSE |
| ENV_2025_03_0419 | sativa | sativa | 0.999307765 | FALSE |
| ENV_2025_03_0420 | sativa | sativa | 0.998742038 | FALSE |
| ENV_2025_03_0421 | sativa | sativa | 0.996964098 | FALSE |
| ENV_2025_03_0422 | sativa | sativa | 0.998371968 | FALSE |
| ENV_2025_03_0423 | sativa | sativa | 0.998699728 | FALSE |
| ENV_2025_03_0424 | sativa | sativa | 0.99852075 | FALSE |
| ENV_2025_06_0049 | sativa | sativa | 0.997729168 | FALSE |
| ENV_2025_06_0050 | sativa | sativa | 0.998329564 | FALSE |
| ENV_2025_06_0051 | sativa | sativa | 0.997259234 | FALSE |
| ENV_2025_06_0052 | sativa | sativa | 0.997636506 | FALSE |
| ENV_2025_06_0053 | sativa | sativa | 0.994035408 | FALSE |
| ENV_2025_06_0054 | sativa | sativa | 0.994951112 | FALSE |
| ENV_2025_06_0055 | sativa | sativa | 0.995002287 | FALSE |
| ENV_2025_06_0056 | sativa | sativa | 0.991601415 | FALSE |
| ENV_2025_03_0173 | varia | varia | 0.634105461 | TRUE |
| ENV_2025_03_0174 | sativa | sativa | 0.995031142 | FALSE |
| ENV_2025_03_0433 | sativa | sativa | 0.999057015 | FALSE |
| ENV_2025_03_0434 | sativa | sativa | 0.999262238 | FALSE |
| ENV_2025_03_0435 | sativa | sativa | 0.997676364 | FALSE |
| ENV_2025_03_0436 | sativa | sativa | 0.998368116 | FALSE |
| ENV_2025_03_0437 | sativa | sativa | 0.999822617 | FALSE |
| ENV_2025_03_0438 | sativa | sativa | 0.999317123 | FALSE |
| ENV_2025_03_0439 | sativa | sativa | 0.999052611 | FALSE |
| ENV_2025_03_0440 | sativa | sativa | 0.999233645 | FALSE |
| ENV_2025_03_0345 | sativa | sativa | 0.999241783 | FALSE |
| ENV_2025_03_0346 | sativa | sativa | 0.998540037 | FALSE |
| ENV_2025_03_0347 | sativa | sativa | 0.999441978 | FALSE |
| ENV_2025_03_0348 | sativa | sativa | 0.998983655 | FALSE |

| code | taxon_passport | taxon_dapc | maximum_membership_probalility | ambiguous |
| --- | --- | --- | --- | --- |
| ENV_2025_03_0349 | sativa | sativa | 0.999410711 | FALSE |
| ENV_2025_03_0350 | sativa | sativa | 0.99932428 | FALSE |
| ENV_2025_03_0351 | sativa | sativa | 0.998093361 | FALSE |
| ENV_2025_03_0352 | sativa | sativa | 0.998342019 | FALSE |
| ENV_2025_03_0153 | sativa | sativa | 0.998855926 | FALSE |
| ENV_2025_03_0154 | sativa | sativa | 0.994294104 | FALSE |
| ENV_2025_03_0155 | sativa | sativa | 0.999297671 | FALSE |
| ENV_2025_03_0156 | sativa | sativa | 0.999345786 | FALSE |
| ENV_2025_03_0157 | sativa | sativa | 0.999272075 | FALSE |
| ENV_2025_03_0158 | sativa | sativa | 0.999265982 | FALSE |
| ENV_2025_03_0159 | sativa | sativa | 0.999473552 | FALSE |
| ENV_2025_03_0160 | sativa | sativa | 0.999238134 | FALSE |
| ENV_2025_06_0058 | sativa | sativa | 0.989648524 | FALSE |
| ENV_2025_06_0059 | caerulea | caerulea | 1 | FALSE |
| ENV_2025_06_0060 | caerulea | caerulea | 1 | FALSE |
| ENV_2025_06_0061 | sativa | sativa | 0.676268029 | TRUE |
| ENV_2025_06_0062 | sativa | sativa | 0.995973758 | FALSE |
| ENV_2025_06_0063 | sativa | sativa | 0.996761709 | FALSE |
| ENV_2025_06_0064 | sativa | sativa | 0.986336461 | FALSE |
| ENV_2025_03_0145 | sativa | sativa | 0.99719788 | FALSE |
| ENV_2025_03_0175 | sativa | sativa | 0.899575393 | TRUE |
| ENV_2025_03_0146 | sativa | sativa | 0.994910542 | FALSE |
| ENV_2025_03_0147 | sativa | sativa | 0.997482716 | FALSE |
| ENV_2025_03_0176 | varia | varia | 0.956045984 | FALSE |
| ENV_2025_03_0148 | varia | sativa | 0.616126789 | TRUE |
| ENV_2025_03_0149 | sativa | sativa | 0.924542742 | FALSE |
| ENV_2025_03_0150 | sativa | sativa | 0.999326482 | FALSE |
| ENV_2025_03_0151 | sativa | sativa | 0.99852031 | FALSE |
| ENV_2025_03_0152 | sativa | sativa | 0.999394379 | FALSE |
| ENV_2025_03_0241 | sativa | sativa | 0.999657015 | FALSE |
| ENV_2025_03_0242 | sativa | sativa | 0.999514371 | FALSE |
| ENV_2025_03_0243 | sativa | sativa | 0.999621063 | FALSE |
| ENV_2025_03_0244 | sativa | sativa | 0.999606918 | FALSE |
| ENV_2025_03_0245 | sativa | sativa | 0.999359426 | FALSE |
| ENV_2025_03_0246 | sativa | sativa | 0.999225791 | FALSE |
| ENV_2025_03_0247 | sativa | sativa | 0.999037079 | FALSE |
| ENV_2025_03_0248 | sativa | sativa | 0.999360431 | FALSE |
| ENV_2025_03_0441 | sativa | sativa | 0.999442794 | FALSE |
| ENV_2025_03_0442 | sativa | sativa | 0.999269336 | FALSE |
| ENV_2025_03_0443 | sativa | sativa | 0.999307595 | FALSE |
| ENV_2025_03_0444 | sativa | sativa | 0.999315453 | FALSE |
| ENV_2025_03_0445 | sativa | sativa | 0.999502143 | FALSE |
| ENV_2025_03_0446 | sativa | sativa | 0.993075892 | FALSE |
| ENV_2025_03_0447 | sativa | sativa | 0.999709096 | FALSE |
| ENV_2025_03_0448 | sativa | sativa | 0.999380787 | FALSE |
| ENV_2025_03_0249 | sativa | sativa | 0.999392314 | FALSE |
| ENV_2025_03_0250 | sativa | sativa | 0.99953766 | FALSE |
| ENV_2025_03_0251 | sativa | sativa | 0.999391286 | FALSE |
| ENV_2025_03_0252 | sativa | sativa | 0.999352986 | FALSE |
| ENV_2025_03_0253 | sativa | sativa | 0.999310424 | FALSE |
| ENV_2025_03_0254 | sativa | sativa | 0.999671043 | FALSE |
| ENV_2025_03_0255 | sativa | sativa | 0.999449998 | FALSE |
| ENV_2025_03_0256 | sativa | sativa | 0.997635961 | FALSE |
| ENV_2025_03_0049 | sativa | sativa | 0.996955907 | FALSE |
| ENV_2025_03_0050 | sativa | sativa | 0.996250185 | FALSE |

| code | taxon_passport | taxon_dapc | maximum_membership_probalility | ambiguous |
| --- | --- | --- | --- | --- |
| ENV_2025_03_0051 | varia | sativa | 0.996427859 | FALSE |
| ENV_2025_03_0052 | varia | sativa | 0.996728346 | FALSE |
| ENV_2025_03_0053 | sativa | sativa | 0.999494298 | FALSE |
| ENV_2025_03_0054 | sativa | sativa | 0.999255468 | FALSE |
| ENV_2025_03_0055 | sativa | sativa | 0.999349564 | FALSE |
| ENV_2025_03_0056 | sativa | sativa | 0.999138255 | FALSE |
| ENV_2025_03_0337 | sativa | sativa | 0.997977597 | FALSE |
| ENV_2025_03_0338 | sativa | sativa | 0.998223286 | FALSE |
| ENV_2025_03_0340 | sativa | sativa | 0.998958381 | FALSE |
| ENV_2025_03_0341 | sativa | sativa | 0.999269947 | FALSE |
| ENV_2025_03_0342 | sativa | sativa | 0.963003208 | FALSE |
| ENV_2025_03_0343 | sativa | sativa | 0.90730175 | FALSE |
| ENV_2025_03_0344 | sativa | varia | 0.705060563 | TRUE |
| ENV_2025_03_0057 | sativa | sativa | 0.904783419 | FALSE |
| ENV_2025_03_0058 | sativa | sativa | 0.718105992 | TRUE |
| ENV_2025_03_0059 | sativa | sativa | 0.977010831 | FALSE |
| ENV_2025_03_0060 | sativa | sativa | 0.86806135 | TRUE |
| ENV_2025_03_0061 | sativa | varia | 0.59947629 | TRUE |
| ENV_2025_03_0354 | caerulea | caerulea | 0.999999999 | FALSE |
| ENV_2025_03_0062 | sativa | sativa | 0.996850101 | FALSE |
| ENV_2025_03_0063 | falcata | sativa | 0.999207555 | FALSE |
| ENV_2025_03_0064 | varia | falcata | 0.907047589 | FALSE |
| ENV_2025_03_0075 | falcata | falcata | 0.967428221 | FALSE |
| ENV_2025_03_0076 | falcata | sativa | 0.978262975 | FALSE |
| ENV_2025_03_0078 | caerulea | caerulea | 0.999899578 | FALSE |
| ENV_2025_03_0079 | sativa | sativa | 0.904940541 | FALSE |
| ENV_2025_03_0080 | sativa | sativa | 0.999031162 | FALSE |
| ENV_2025_03_0457 | sativa | varia | 0.675654979 | TRUE |
| ENV_2025_03_0458 | sativa | varia | 0.596184696 | TRUE |
| ENV_2025_03_0459 | sativa | sativa | 0.550394256 | TRUE |
| ENV_2025_03_0460 | sativa | sativa | 0.981280426 | FALSE |
| ENV_2025_03_0461 | sativa | sativa | 0.999402118 | FALSE |
| ENV_2025_03_0462 | sativa | sativa | 0.995855317 | FALSE |
| ENV_2025_03_0463 | sativa | sativa | 0.994485688 | FALSE |
| ENV_2025_03_0464 | sativa | sativa | 0.995411992 | FALSE |
| ENV_2025_03_0565 | sativa | sativa | 0.987992895 | FALSE |
| ENV_2025_03_0473 | sativa | sativa | 0.997967861 | FALSE |
| ENV_2025_03_0474 | sativa | sativa | 0.978830577 | FALSE |
| ENV_2025_03_0475 | sativa | sativa | 0.980362282 | FALSE |
| ENV_2025_03_0476 | sativa | caerulea | 0.984848325 | FALSE |
| ENV_2025_03_0477 | sativa | sativa | 0.992106216 | FALSE |
| ENV_2025_03_0478 | sativa | sativa | 0.989353542 | FALSE |
| ENV_2025_03_0479 | sativa | sativa | 0.998010219 | FALSE |
| ENV_2025_03_0480 | sativa | sativa | 0.985127082 | FALSE |
| ENV_2025_03_0082 | sativa | sativa | 0.987117698 | FALSE |
| ENV_2025_03_0083 | sativa | sativa | 0.996036996 | FALSE |
| ENV_2025_03_0084 | sativa | sativa | 0.996655549 | FALSE |
| ENV_2025_03_0085 | caerulea | caerulea | 1 | FALSE |
| ENV_2025_03_0086 | sativa | varia | 0.728360703 | TRUE |
| ENV_2025_03_0087 | sativa | sativa | 0.983575827 | FALSE |
| ENV_2025_03_0088 | sativa | sativa | 0.973678096 | FALSE |
| ENV_2025_03_0377 | sativa | sativa | 0.986364845 | FALSE |
| ENV_2025_03_0378 | sativa | sativa | 0.982834487 | FALSE |
| ENV_2025_03_0379 | varia | sativa | 0.983267604 | FALSE |
| ENV_2025_03_0383 | falcata | falcata | 0.999991642 | FALSE |

| code | taxon_passport | taxon_dapc | maximum_membership_probalility | ambiguous |
|---|---|---|---|---|
| ENV_2025_03_0108 | NA | sativa | 0.998076059 | FALSE |
| ENV_2025_03_0398 | NA | falcata | 0.999369196 | FALSE |
| ENV_2025_04_0364 | NA | caerulea | 1 | FALSE |
| ENV_2025_04_0573 | NA | sativa | 0.996360461 | FALSE |
| ENV_2025_04_0574 | NA | sativa | 0.997985505 | FALSE |
| ENV_2025_04_0575 | NA | falcata | 0.945133851 | FALSE |
| ENV_2025_03_0185 | NA | sativa | 0.990421319 | FALSE |
| ENV_2025_03_0186 | NA | sativa | 0.951050056 | FALSE |
| ENV_2025_03_0187 | NA | sativa | 0.992400431 | FALSE |
| ENV_2025_03_0188 | NA | sativa | 0.996516943 | FALSE |
| ENV_2025_03_0189 | NA | sativa | 0.998076918 | FALSE |
| ENV_2025_03_0190 | NA | sativa | 0.995301169 | FALSE |
| ENV_2025_03_0191 | NA | sativa | 0.998010879 | FALSE |
| ENV_2025_03_0192 | NA | sativa | 0.972193888 | FALSE |
| ENV_2025_03_0265 | NA | sativa | 0.997874408 | FALSE |
| ENV_2025_03_0266 | NA | sativa | 0.993078523 | FALSE |
| ENV_2025_03_0267 | NA | sativa | 0.985922725 | FALSE |
| ENV_2025_03_0268 | NA | sativa | 0.996035184 | FALSE |
| ENV_2025_03_0269 | NA | sativa | 0.971640706 | FALSE |
| ENV_2025_03_0270 | NA | sativa | 0.978461958 | FALSE |
| ENV_2025_03_0271 | NA | sativa | 0.99523502 | FALSE |
| ENV_2025_03_0272 | NA | sativa | 0.996953599 | FALSE |
| ENV_2025_03_0361 | NA | sativa | 0.992586727 | FALSE |
| ENV_2025_03_0362 | NA | sativa | 0.966687169 | FALSE |
| ENV_2025_03_0363 | NA | sativa | 0.961211355 | FALSE |
| ENV_2025_03_0364 | NA | sativa | 0.994216928 | FALSE |
| ENV_2025_03_0365 | NA | sativa | 0.997483107 | FALSE |
| ENV_2025_03_0366 | NA | sativa | 0.994042421 | FALSE |
| ENV_2025_03_0367 | NA | sativa | 0.970172094 | FALSE |
| ENV_2025_03_0368 | NA | sativa | 0.950533935 | FALSE |
| ENV_2025_03_0569 | NA | sativa | 0.996343921 | FALSE |
| ENV_2025_03_0570 | NA | sativa | 0.997809793 | FALSE |
| ENV_2025_03_0571 | NA | sativa | 0.996504504 | FALSE |
| ENV_2025_03_0572 | NA | sativa | 0.982886743 | FALSE |
| ENV_2025_03_0573 | NA | sativa | 0.968743876 | FALSE |
| ENV_2025_03_0574 | NA | sativa | 0.996504443 | FALSE |
| ENV_2025_03_0575 | NA | sativa | 0.997156147 | FALSE |
| ENV_2025_03_0576 | NA | sativa | 0.999141003 | FALSE |
| ENV_2025_03_0449 | NA | sativa | 0.993925567 | FALSE |
| ENV_2025_03_0450 | NA | sativa | 0.966532823 | FALSE |
| ENV_2025_03_0451 | NA | sativa | 0.976608743 | FALSE |
| ENV_2025_03_0452 | NA | sativa | 0.991059621 | FALSE |
| ENV_2025_03_0453 | NA | sativa | 0.987904205 | FALSE |
| ENV_2025_03_0454 | NA | sativa | 0.991375465 | FALSE |
| ENV_2025_03_0455 | NA | sativa | 0.987949115 | FALSE |
| ENV_2025_03_0456 | NA | sativa | 0.981562841 | FALSE |
| ENV_2025_03_0561 | NA | sativa | 0.968362803 | FALSE |
| ENV_2025_03_0562 | NA | sativa | 0.995748957 | FALSE |
| ENV_2025_03_0563 | NA | sativa | 0.997747374 | FALSE |
| ENV_2025_03_0564 | NA | sativa | 0.99113997 | FALSE |

**Supplementary Table 2 | $f_3$ admixture statistics for pairwise source combinations.** Cluster abbreviations are as in **Figure 2**.

| target | source1 | source2 | f3_estimate | f3_bjack_mean | f3_bjack_se | Z_score | significant_Z |
|---|---|---|---|---|---|---|---|
| *varia* | *caerulea* | *falcata* | -0.03230213 | -0.03217052 | 0.00103448 | -31.0982779 | TRUE |
| *varia* | *falcata* | *sativa* (wild) | -0.021773899 | -0.02167505 | 0.00090738 | -23.8875969 | TRUE |
| *sativa* (wild) | *caerulea* | *falcata* | 0.006539582 | 0.00658267 | 0.00125603 | 5.24083214 | FALSE |
| *caerulea* | *sativa* (wild) | *varia* | 0.02378763 | 0.02370912 | 0.00158054 | 15.0006122 | FALSE |
| *caerulea* | *falcata* | *sativa* (wild) | 0.036661942 | 0.03653936 | 0.0021773 | 16.781989 | FALSE |
| *sativa* (wild) | *caerulea* | *varia* | 0.017950841 | 0.0179619 | 0.00102884 | 17.4584712 | FALSE |
| *caerulea* | *falcata* | *varia* | 0.135021667 | 0.13445969 | 0.00475243 | 28.292829 | FALSE |
| *varia* | *caerulea* | *sativa* (wild) | 0.058661773 | 0.05842624 | 0.00202687 | 28.8258647 | FALSE |
| *sativa* (wild) | *falcata* | *varia* | 0.105132851 | 0.10480815 | 0.00314907 | 33.2822992 | FALSE |
| *falcata* | *sativa* (wild) | *varia* | 0.05708911 | 0.05697321 | 0.00163166 | 34.9172554 | FALSE |
| *falcata* | *caerulea* | *varia* | 0.067424202 | 0.0672762 | 0.00181309 | 37.1058949 | FALSE |
| *falcata* | *caerulea* | *sativa* (wild) | 0.146384296 | 0.14590855 | 0.00388358 | 37.5706007 | FALSE |
| EASIA | *falcata* | *sativa* | -0.01329024 | -0.01335227 | 0.00067191 | -19.8722476 | TRUE |
| SCAND | *falcata* | *sativa* | -0.013541094 | -0.0135585 | 0.00085467 | -15.8639911 | TRUE |
| EASIA | *sativa* | *varia* | -0.004155162 | -0.00417252 | 0.00046338 | -9.00450291 | TRUE |
| EASIA | *caerulea* | *falcata* | -0.010173135 | -0.01023857 | 0.00121014 | -8.46064865 | TRUE |
| NAMER | *falcata* | *sativa* | -0.003797384 | -0.00383074 | 0.0007549 | -5.0744653 | TRUE |
| SCAND | *caerulea* | *falcata* | -0.004243336 | -0.00435408 | 0.00140761 | -3.09323239 | TRUE |
| SEEUR | *falcata* | *sativa* | -0.000296486 | -0.00037693 | 0.00066942 | -0.56307231 | FALSE |
| SCAND | *sativa* | *varia* | 0.000544594 | 0.00048236 | 0.00063653 | 0.75779811 | FALSE |
| WCEUR | *falcata* | *sativa* | 0.000755426 | 0.00065367 | 0.00083265 | 0.78504207 | FALSE |
| NAMER | *caerulea* | *falcata* | 0.00508678 | 0.00499983 | 0.00146037 | 3.423682 | FALSE |
| NAMER | *sativa* | *varia* | 0.003493159 | 0.00344502 | 0.00058892 | 5.84970368 | FALSE |
| SEEUR | *caerulea* | *falcata* | 0.009235494 | 0.00909445 | 0.00152629 | 5.95853755 | FALSE |
| CANEA | *caerulea* | *sativa* | 0.001481398 | 0.00144102 | 0.00024054 | 5.99067095 | FALSE |
| WCEUR | *caerulea* | *falcata* | 0.010322673 | 0.0101463 | 0.00155568 | 6.52209976 | FALSE |
| SEEUR | *sativa* | *varia* | 0.00413871 | 0.00404067 | 0.00050757 | 7.96073484 | FALSE |
| EASIA | *caerulea* | *varia* | 0.009392811 | 0.00934164 | 0.00097981 | 9.53415467 | FALSE |
| CANEA | *caerulea* | *falcata* | 0.01347649 | 0.01340533 | 0.001311 | 10.225278 | FALSE |
| WCEUR | *sativa* | *varia* | 0.007294785 | 0.00718312 | 0.00069798 | 10.291376 | FALSE |

| target | source1 | source2 | f3_estimate | f3_bjack_mean | f3_bjack_se | Z_score | significant_Z |
|---|---|---|---|---|---|---|---|
| SAMEA | *caerulea* | *falcata* | 0.025210072 | 0.02507281 | 0.00162427 | 15.4363203 | FALSE |
| SCAND | *caerulea* | *varia* | 0.019947342 | 0.01976921 | 0.00118502 | 16.6826595 | FALSE |
| EASIA | *caerulea* | *sativa* | 0.009196732 | 0.00919965 | 0.00052999 | 17.3580448 | FALSE |
| NAMER | *caerulea* | *varia* | 0.02284346 | 0.02271499 | 0.00124003 | 18.3180909 | FALSE |
| SEEUR | *caerulea* | *varia* | 0.024304758 | 0.02411885 | 0.00130706 | 18.4527642 | FALSE |
| WCEUR | *caerulea* | *sativa* | 0.017446508 | 0.01729321 | 0.00090206 | 19.1708562 | FALSE |
| CANEA | *falcata* | *sativa* | 0.008340155 | 0.00828094 | 0.00043 | 19.2579526 | FALSE |
| CANEA | *sativa* | *varia* | 0.005903354 | 0.00584663 | 0.00030042 | 19.4614039 | FALSE |
| WCEUR | *caerulea* | *varia* | 0.027379812 | 0.02716591 | 0.00136996 | 19.829778 | FALSE |
| CANEA | *caerulea* | *varia* | 0.022194811 | 0.02209753 | 0.00110191 | 20.0537779 | FALSE |
| SAMEA | *caerulea* | *sativa* | 0.009446993 | 0.00928868 | 0.00044834 | 20.7178248 | FALSE |
| SAMER | *caerulea* | *falcata* | 0.038728784 | 0.03862892 | 0.00185905 | 20.7788171 | FALSE |
| SEEUR | *caerulea* | *sativa* | 0.010756737 | 0.01061203 | 0.0005041 | 21.0515736 | FALSE |
| SCAND | *caerulea* | *sativa* | 0.023495525 | 0.02325126 | 0.0010098 | 23.0255798 | FALSE |
| SAMEA | *falcata* | *sativa* | 0.015085055 | 0.01502272 | 0.00063091 | 23.8112945 | FALSE |
| NAMER | *caerulea* | *sativa* | 0.014440606 | 0.01431963 | 0.00059886 | 23.911658 | FALSE |
| SAMEA | *caerulea* | *varia* | 0.034541989 | 0.03434194 | 0.00141454 | 24.277825 | FALSE |
| SAMEA | *sativa* | *varia* | 0.013188966 | 0.01309256 | 0.00050978 | 25.6828682 | FALSE |
| SAMER | *caerulea* | *varia* | 0.046333868 | 0.04618312 | 0.00164107 | 28.1420381 | FALSE |
| SAMER | *caerulea* | *sativa* | 0.017344119 | 0.01724466 | 0.00058803 | 29.3259855 | FALSE |
| SAMER | *falcata* | *sativa* | 0.028039205 | 0.02799417 | 0.00095117 | 29.4313215 | FALSE |
| EASIA | *falcata* | *varia* | 0.072664828 | 0.07219005 | 0.00234206 | 30.8232577 | FALSE |
| CANEA | *falcata* | *varia* | 0.12076713 | 0.12029954 | 0.00373127 | 32.2409 | FALSE |
| SAMER | *sativa* | *varia* | 0.024087767 | 0.02401643 | 0.00074019 | 32.4463835 | FALSE |
| WCEUR | *falcata* | *varia* | 0.097162281 | 0.09666315 | 0.00291341 | 33.1787296 | FALSE |
| SEEUR | *falcata* | *varia* | 0.100681162 | 0.10022438 | 0.00301104 | 33.2856231 | FALSE |
| SAMEA | *falcata* | *varia* | 0.132492829 | 0.13203557 | 0.00396495 | 33.3007248 | FALSE |
| SCAND | *falcata* | *varia* | 0.065990453 | 0.06574833 | 0.00196733 | 33.4200991 | FALSE |
| SAMER | *falcata* | *varia* | 0.152042678 | 0.15162374 | 0.00445293 | 34.0503188 | FALSE |
| NAMER | *falcata* | *varia* | 0.090654429 | 0.09028462 | 0.00265109 | 34.0556625 | FALSE |

**Supplementary Table 3 | Comparison of alternative demographic histories for the *Medicago sativa* complex.** The best-supported model is highlighted in blue.

| model | Log(L) | k | AIC | Δi | AIC weight | N[S] | N[C] | N[V4] | N[V2] | N[F2] | N[F4] | N[ANC] | T[V4] | T[V2] |
|---|---|---|---|---|---|---|---|---|---|---|---|---|---|---|
| Model01 | -789463.442 | 11 | 3635635.5 | 22795.3 | 0 | 21233339 | 14804296 | 9020293 | 8343201 | 7877856 | 76290653 | 71858392 | 338450 | 620724 |
| Model02 | -789398.021 | 11 | 3635334.2 | 22494 | 0 | 25174397 | 15656603 | 7209872 | 12280022 | 4847793 | 20742138 | 76774937 | 245467 | 1473567 |
| Model03 | -789346.937 | 11 | 3635099 | 22258.8 | 0 | 24376160 | 14870494 | 35181706 | 10137809 | 4872471 | 15571971 | 72928279 | 481162 | 1209686 |
| Model04 | -789401.038 | 11 | 3635348.1 | 22507.9 | 0 | 25418497 | 14804487 | 34536118 | 12607896 | 6107982 | 20768473 | 72718765 | 696430 | 745506 |
| Model05 | -788128.041 | 13 | 3629489.8 | 16649.6 | 0 | 36221924 | 14511007 | 10570174 | 6801940 | 6897327 | 86788329 | 68482159 | 392042 | 481971 |
| Model06 | -788295.76 | 13 | 3630262.1 | 17421.9 | 0 | 51346065 | 17013113 | 7704781 | 14254797 | 5385830 | 29471511 | 71584573 | 267494 | 3852873 |
| Model07 | -788306.995 | 13 | 3630313.9 | 17473.7 | 0 | 42865624 | 16205095 | 26089572 | 10902142 | 5328714 | 22740623 | 78742120 | 487575 | 2798897 |
| Model08 | -788489.796 | 13 | 3631155.7 | 18315.5 | 0 | 32730800 | 14877649 | 44910680 | 12621996 | 5868002 | 20733495 | 71477701 | 558234 | 658301 |
| Model09 | -784630.39 | 19 | 3613394.5 | 554.3 | 4.35E-121 | 28898859 | 15651507 | 12579500 | 1974056 | 8926114 | 7343931 | 54737205 | 366111 | 925893 |
| Model10 | -785516.052 | 19 | 3617473.1 | 4632.9 | 0 | 36070825 | 16971792 | 11164265 | 4132982 | 8477575 | 11521169 | 69103903 | 348627 | 4938936 |
| Model11 | -785333.928 | 19 | 3616634.4 | 3794.2 | 0 | 26408114 | 15391176 | 3719428 | 6201966 | 5884894 | 7642600 | 59802647 | 240429 | 4718571 |
| Model12 | -784648.696 | 19 | 3613478.8 | 638.6 | 2.15E-139 | 23759330 | 15081996 | 6521362 | 2805308 | 10087873 | 3459641 | 48979080 | 257606 | 511284 |
| Model13 | -784641.337 | 21 | 3613448.9 | 608.7 | 6.65E-133 | 21270331 | 13662073 | 10506628 | 1941572 | 7647822 | 4681594 | 45574969 | 289840 | 680892 |
| Model14 | -784768.609 | 21 | 3614035 | 1194.8 | 3.56E-260 | 24492925 | 15190005 | 11658353 | 8208637 | 2370564 | 6180409 | 48083974 | 285139 | 4891168 |
| **Model15** | **-784509.16** | **21** | **3612840.2** | **0** | **1** | **23380603** | **13101352** | **4878952** | **7884408** | **2048557** | **6299817** | **43524849** | **268375** | **4842867** |
| Model16 | -784692.676 | 21 | 3613685.3 | 845.1 | 3.05E-184 | 24904884 | 14581475 | 6440825 | 2977888 | 9324581 | 4353339 | 49447349 | 308711 | 537538 |

| model | T[F2] | T[F4] | mr[CV2] | mr[V2C] | mr[F2V2] | mr[V2F2] | mr[SV4] | mr[V4S] | mr[F4V4] | mr[V4F4] | ma[CF] | ma[FC] |
|---|---|---|---|---|---|---|---|---|---|---|---|---|
| Model01 | 1505733 | 612825 | - | - | - | - | - | - | - | - | - | - |
| Model02 | 545269 | 432754 | - | - | - | - | - | - | - | - | - | - |
| Model03 | 566985 | 500638 | - | - | - | - | - | - | - | - | - | - |
| Model04 | 1141141 | 591723 | - | - | - | - | - | - | - | - | - | - |
| Model05 | 2487504 | 474002 | - | - | - | - | - | - | - | - | - | - |
| Model06 | 554741 | 450157 | 1.08E-07 | 2.15E-07 | - | - | - | - | - | - | - | - |
| Model07 | 586726 | 500509 | 1.07E-07 | 3.78E-07 | - | - | - | - | - | - | - | - |
| Model08 | 1874368 | 564448 | - | - | - | - | - | - | - | - | - | - |
| Model09 | 4940938 | 424839 | 1.98E-07 | 1.65E-06 | 6.35E-07 | 2.07E-06 | 5.71E-07 | 5.08E-09 | 2.11E-06 | 7.91E-08 | - | - |
| Model10 | 4845225 | 484970 | 7.01E-08 | 6.77E-07 | 3.03E-07 | 9.13E-07 | 4.16E-07 | 3.87E-08 | 1.60E-06 | 1.98E-07 | - | - |
| Model11 | 4552019 | 602844 | 7.84E-08 | 3.79E-07 | 4.99E-07 | 4.79E-07 | 6.06E-07 | 2.00E-06 | 2.53E-06 | 2.00E-06 | - | - |
| Model12 | 4920294 | 506081 | 2.56E-07 | 1.53E-06 | 1.54E-06 | 2.20E-07 | 7.31E-07 | 1.86E-06 | 5.41E-06 | 7.19E-08 | - | - |
| Model13 | 4793780 | 325900 | 2.57E-07 | 1.54E-06 | 8.89E-07 | 1.74E-06 | 8.61E-07 | 2.08E-08 | 2.86E-06 | 4.57E-08 | - | - |

| model | T[F2] | T[F4] | mr[CV2] | mr[V2C] | mr[F2V2] | mr[V2F2] | mr[SV4] | mr[V4S] | mr[F4V4] | mr[V4F4] | ma[CF] | ma[FC] |
|---|---|---|---|---|---|---|---|---|---|---|---|---|
| Model14 | 754529 | 296692 | 1.39E-07 | 8.97E-07 | 2.26E-06 | 1.83E-09 | 7.34E-07 | 1.72E-09 | 3.09E-06 | 1.65E-08 | 1.31E-09 | 7.62E-09 |
| **Model15** | **1117523** | **369347** | **1.22E-07** | **6.36E-07** | **2.26E-06** | **4.20E-09** | **5.74E-07** | **1.81E-06** | **2.89E-06** | **5.61E-07** | **1.25E-09** | **1.17E-08** |
| Model16 | 4860649 | 517917 | 1.98E-07 | 1.41E-06 | 1.38E-06 | 2.49E-07 | 6.15E-07 | 1.73E-06 | 4.29E-06 | 5.44E-08 | - | - |

Log(L): maximum composite log10-likelihood of the data given the model;
k: number of estimated parameters;
AIC: Akaike information criterion;
Δi: AIC difference between model i and the model with minimum AIC ($\Delta i < 2$ indicates substantial empirical support; Burnham & Anderson, 2002);
AIC weight: relative support for each model, normalized so that weights sum to 1;
N[lineage] and T[lineage]: effective population size and divergence/event time associated with each lineage, respectively.
N[ANCES]: ancestral population size;
mr[XY] and ma[XY]: recent and ancestral migration rates, respectively, from lineage X to lineage Y.
Population sizes are given as numbers of individuals, divergence/event times in generations, and migration rates as per-generation proportions.
Lineage abbreviations are S, *sativa*; C, *caerulea*; F2, diploid *falcata*; F4, tetraploid *falcata*; V2, diploid *varia*; and V4, tetraploid *varia*.

**Supplementary Table 4 | Maximum-likelihood point estimates and 95% confidence intervals for demographic parameters of the best-supported evolutionary history model for the *Medicago sativa* complex.** Parameter definitions are as in **Supplementary Table 3.**

| Type | Parameter | Point_estimate | CI95_lower | CI95_upper |
| --- | --- | --- | --- | --- |
| Effective population sizes | N[ANC] | 43524849 | 39394977 | 49086972 |
| | N[S] | 23380603 | 17692035 | 26499629 |
| | N[C] | 13101352 | 12090292 | 14729609 |
| | N[V2] | 7884408 | 6597598 | 8722975 |
| | N[F4] | 6299817 | 4661390 | 6985761 |
| | N[V4] | 4878952 | 3612451 | 6538524 |
| | N[F2] | 2048557 | 1685547 | 2559731 |
| Divergence/event times | T[V2] | 4842867 | 4754894 | 4940209 |
| | T[F2] | 1117523 | 1013399 | 1176039 |
| | T[F4] | 369347 | 351680 | 454122 |
| | T[V4] | 268375 | 234144 | 324226 |
| Gene flow | mr[F4V4] | 2.89E-06 | 2.72E-06 | 3.94E-06 |
| | mr[F2V2] | 2.26E-06 | 1.78E-06 | 2.68E-06 |
| | mr[V4S] | 1.81E-06 | 1.45E-06 | 2.30E-06 |
| | mr[V2C] | 6.36E-07 | 5.54E-07 | 7.35E-07 |
| | mr[SV4] | 5.74E-07 | 4.69E-07 | 7.09E-07 |
| | mr[V4F4] | 5.61E-07 | 4.55E-08 | 1.15E-06 |
| | mr[CV2] | 1.22E-07 | 1.08E-07 | 1.51E-07 |
| | ma[FC] | 1.17E-08 | 2.01E-09 | 1.35E-08 |
| | mr[V2F2] | 4.20E-09 | 2.36E-09 | 1.88E-08 |
| | ma[CF] | 1.25E-09 | 9.50E-10 | 3.55E-09 |

**Supplementary Table 5 | Composition of the 21 DAPC-identified genetic clusters, with high-confidence assignments flagged (post. prob. ≥ 0.95).** Original accession names and corresponding passport IDs are provided in **Supplementary Table 11**.

| code | country | taxon_passport | taxon_dapc | status | cluster | cluster_short | high_confidence |
|---|---|---|---|---|---|---|---|
| ENV_2025_03_0001 | JPN | sativa | sativa | CULTIVATED | South America | SAMER | TRUE |
| ENV_2025_03_0002 | JPN | sativa | sativa | CULTIVATED | Western & Central Europe | WCEUR | TRUE |
| ENV_2025_03_0004 | JPN | sativa | sativa | CULTIVATED | South Asia & Middle East | SAMEA | TRUE |
| ENV_2025_03_0005 | JPN | sativa | sativa | CULTIVATED | Southern & Eastern Europe | SEEUR | TRUE |
| ENV_2025_03_0006 | JPN | sativa | sativa | CULTIVATED | Western & Central Europe | WCEUR | TRUE |
| ENV_2025_03_0007 | JPN | sativa | sativa | CULTIVATED | Southern & Eastern Europe | SEEUR | TRUE |
| ENV_2025_03_0008 | JPN | sativa | sativa | CULTIVATED | Western & Central Europe | WCEUR | TRUE |
| ENV_2025_03_0009 | USA | sativa | sativa | CULTIVATED | Central Asia & Near East | CANEA | TRUE |
| ENV_2025_03_0010 | BIH | sativa | sativa | CULTIVATED | Western & Central Europe | WCEUR | TRUE |
| ENV_2025_03_0011 | BIH | sativa | sativa | CULTIVATED | South Asia & Middle East | SAMEA | TRUE |
| ENV_2025_03_0012 | NA | sativa | sativa | CULTIVATED | Western & Central Europe | WCEUR | FALSE |
| ENV_2025_03_0013 | NA | sativa | sativa | CULTIVATED | South Asia & Middle East | SAMEA | TRUE |
| ENV_2025_03_0014 | SRB | sativa | sativa | CULTIVATED | Southern & Eastern Europe | SEEUR | TRUE |
| ENV_2025_03_0015 | SRB | sativa | sativa | CULTIVATED | Southern & Eastern Europe | SEEUR | TRUE |
| ENV_2025_03_0016 | POL | varia | sativa | CULTIVATED | Western & Central Europe | WCEUR | TRUE |
| ENV_2025_03_0018 | GBR | sativa | sativa | CULTIVATED | South America | SAMER | TRUE |
| ENV_2025_03_0019 | FRA | sativa | sativa | LANDRACE | Western & Central Europe | WCEUR | TRUE |
| ENV_2025_03_0020 | FRA | sativa | sativa | CULTIVATED | Western & Central Europe | WCEUR | TRUE |
| ENV_2025_03_0021 | ESP | sativa | sativa | WILD | Spain | SPAIN | TRUE |
| ENV_2025_03_0022 | ESP | sativa | sativa | WILD | Spain | SPAIN | TRUE |
| ENV_2025_03_0023 | ESP | sativa | sativa | WILD | Spain | SPAIN | TRUE |
| ENV_2025_03_0024 | ESP | sativa | sativa | WILD | Spain | SPAIN | TRUE |
| ENV_2025_03_0025 | ESP | sativa | sativa | WILD | Spain | SPAIN | TRUE |
| ENV_2025_03_0026 | ESP | sativa | sativa | WILD | Spain | SPAIN | TRUE |
| ENV_2025_03_0027 | ESP | sativa | sativa | WILD | Spain | SPAIN | TRUE |
| ENV_2025_03_0028 | ESP | sativa | sativa | WILD | Spain | SPAIN | TRUE |
| ENV_2025_03_0029 | ESP | sativa | sativa | WILD | Spain | SPAIN | TRUE |
| ENV_2025_03_0030 | ESP | sativa | sativa | WILD | Spain | SPAIN | TRUE |
| ENV_2025_03_0031 | ESP | sativa | sativa | WILD | Spain | SPAIN | TRUE |
| ENV_2025_03_0032 | ESP | sativa | sativa | WILD | Spain | SPAIN | TRUE |
| ENV_2025_03_0033 | AFG | sativa | sativa | LANDRACE | Central Asia & Near East | CANEA | TRUE |
| ENV_2025_03_0034 | AFG | sativa | sativa | LANDRACE | Central Asia & Near East | CANEA | TRUE |

| code | country | taxon_passport | taxon_dapc | status | cluster | cluster_short | high_confidence |
| --- | --- | --- | --- | --- | --- | --- | --- |
| ENV_2025_03_0035 | AFG | sativa | sativa | LANDRACE | Central Asia & Near East | CANEA | TRUE |
| ENV_2025_03_0036 | CAN | sativa | sativa | LANDRACE | Southern & Eastern Europe | SEEUR | TRUE |
| ENV_2025_03_0037 | AZE | sativa | sativa | LANDRACE | South America | SAMER | TRUE |
| ENV_2025_03_0038 | BGR | sativa | sativa | CULTIVATED | Southern & Eastern Europe | SEEUR | TRUE |
| ENV_2025_03_0039 | BGR | sativa | sativa | LANDRACE | Southern & Eastern Europe | SEEUR | TRUE |
| ENV_2025_03_0040 | BGR | sativa | sativa | LANDRACE | Western & Central Europe | WCEUR | TRUE |
| ENV_2025_03_0041 | ESP | sativa | sativa | LANDRACE | South America | SAMER | TRUE |
| ENV_2025_03_0043 | CHL | sativa | sativa | CULTIVATED | South Asia & Middle East | SAMEA | TRUE |
| ENV_2025_03_0044 | CHL | sativa | sativa | LANDRACE | Southern & Eastern Europe | SEEUR | TRUE |
| ENV_2025_03_0045 | ESP | sativa | sativa | CULTIVATED | Southern & Eastern Europe | SEEUR | TRUE |
| ENV_2025_03_0046 | AFG | sativa | sativa | CULTIVATED | Central Asia & Near East | CANEA | TRUE |
| ENV_2025_03_0047 | ESP | sativa | sativa | LANDRACE | Central Asia & Near East | CANEA | TRUE |
| ENV_2025_03_0048 | ARG | sativa | sativa | CULTIVATED | South America | SAMER | TRUE |
| ENV_2025_03_0049 | AZE | sativa | sativa | WILD | Caucasus & Mediterranean Basin | CAUME | FALSE |
| ENV_2025_03_0050 | AZE | sativa | sativa | WILD | Irano-Turanian Region | IRTUR | TRUE |
| ENV_2025_03_0051 | ARM | varia | sativa | WILD | Caucasus & Mediterranean Basin | CAUME | FALSE |
| ENV_2025_03_0052 | TJK | varia | sativa | CULTIVATED | Central Asia & Near East | CANEA | TRUE |
| ENV_2025_03_0054 | YEM | sativa | sativa | WILD | Irano-Turanian Region | IRTUR | TRUE |
| ENV_2025_03_0055 | YEM | sativa | sativa | WILD | Irano-Turanian Region | IRTUR | FALSE |
| ENV_2025_03_0056 | DNK | sativa | sativa | LANDRACE | Western & Central Europe | WCEUR | TRUE |
| ENV_2025_03_0057 | PAK | sativa | sativa | LANDRACE | East Asia | EASIA | TRUE |
| ENV_2025_03_0059 | PAK | sativa | sativa | LANDRACE | Central Asia & Near East | CANEA | TRUE |
| ENV_2025_03_0062 | TJK | sativa | sativa | LANDRACE | Scandinavia | SCAND | TRUE |
| ENV_2025_03_0064 | SWE | varia | falcata | LANDRACE | Europe | EUROP | TRUE |
| ENV_2025_03_0065 | CAN | sativa | sativa | CULTIVATED | North America | NAMER | TRUE |
| ENV_2025_03_0066 | FRA | sativa | sativa | CULTIVATED | Western & Central Europe | WCEUR | TRUE |
| ENV_2025_03_0067 | FRA | sativa | sativa | CULTIVATED | Western & Central Europe | WCEUR | TRUE |
| ENV_2025_03_0068 | HRV | sativa | sativa | CULTIVATED | Western & Central Europe | WCEUR | TRUE |
| ENV_2025_03_0069 | HRV | sativa | sativa | CULTIVATED | Western & Central Europe | WCEUR | TRUE |
| ENV_2025_03_0070 | FRA | sativa | sativa | CULTIVATED | Western & Central Europe | WCEUR | TRUE |
| ENV_2025_03_0071 | SRB | sativa | sativa | CULTIVATED | Southern & Eastern Europe | SEEUR | TRUE |
| ENV_2025_03_0072 | SRB | sativa | sativa | CULTIVATED | Southern & Eastern Europe | SEEUR | FALSE |
| ENV_2025_03_0075 | SWE | falcata | falcata | LANDRACE | Europe | EUROP | TRUE |
| ENV_2025_03_0076 | SWE | falcata | sativa | LANDRACE | Scandinavia | SCAND | TRUE |
| ENV_2025_03_0078 | ARM | caerulea | caerulea | CULTIVATED | Caucasus & Anatolia | CAUAN | TRUE |

| code | country | taxon_passport | taxon_dapc | status | cluster | cluster_short | high_confidence |
|---|---|---|---|---|---|---|---|
| ENV_2025_03_0079 | PAK | sativa | sativa | CULTIVATED | East Asia | EASIA | TRUE |
| ENV_2025_03_0080 | TKM | sativa | sativa | LANDRACE | Central Asia & Near East | CANEA | FALSE |
| ENV_2025_03_0082 | TJK | sativa | sativa | CULTIVATED | Central Asia & Near East | CANEA | TRUE |
| ENV_2025_03_0083 | TJK | sativa | sativa | LANDRACE | Central Asia & Near East | CANEA | TRUE |
| ENV_2025_03_0084 | TJK | sativa | sativa | WILD | Irano-Turanian Region | IRTUR | TRUE |
| ENV_2025_03_0085 | ARM | caerulea | caerulea | WILD | Caucasus & Anatolia | CAUAN | TRUE |
| ENV_2025_03_0087 | TJK | sativa | sativa | CULTIVATED | Southern & Eastern Europe | SEEUR | TRUE |
| ENV_2025_03_0088 | TJK | sativa | sativa | WILD | Irano-Turanian Region | IRTUR | TRUE |
| ENV_2025_03_0089 | TUR | sativa | sativa | CULTIVATED | South Asia & Middle East | SAMEA | TRUE |
| ENV_2025_03_0090 | TUR | sativa | sativa | LANDRACE | South Asia & Middle East | SAMEA | TRUE |
| ENV_2025_03_0091 | TUR | sativa | sativa | CULTIVATED | Southern & Eastern Europe | SEEUR | TRUE |
| ENV_2025_03_0097 | FRA | sativa | sativa | CULTIVATED | Western & Central Europe | WCEUR | TRUE |
| ENV_2025_03_0098 | FRA | sativa | sativa | CULTIVATED | Southern & Eastern Europe | SEEUR | TRUE |
| ENV_2025_03_0100 | TUN | sativa | sativa | CULTIVATED | South Asia & Middle East | SAMEA | TRUE |
| ENV_2025_03_0101 | TUN | sativa | sativa | LANDRACE | South America | SAMER | TRUE |
| ENV_2025_03_0102 | CHN | sativa | sativa | CULTIVATED | North America | NAMER | TRUE |
| ENV_2025_03_0103 | CHN | sativa | sativa | CULTIVATED | South Asia & Middle East | SAMEA | TRUE |
| ENV_2025_03_0104 | CHN | sativa | sativa | CULTIVATED | East Asia | EASIA | TRUE |
| ENV_2025_03_0107 | MEX | sativa | sativa | CULTIVATED | South America | SAMER | TRUE |
| ENV_2025_03_0110 | HRV | sativa | sativa | CULTIVATED | Western & Central Europe | WCEUR | TRUE |
| ENV_2025_03_0111 | HRV | sativa | sativa | CULTIVATED | Western & Central Europe | WCEUR | TRUE |
| ENV_2025_03_0112 | HRV | sativa | sativa | CULTIVATED | Western & Central Europe | WCEUR | TRUE |
| ENV_2025_03_0113 | FRA | sativa | sativa | CULTIVATED | Western & Central Europe | WCEUR | TRUE |
| ENV_2025_03_0114 | FRA | sativa | sativa | CULTIVATED | Western & Central Europe | WCEUR | TRUE |
| ENV_2025_03_0115 | FRA | sativa | sativa | CULTIVATED | Western & Central Europe | WCEUR | TRUE |
| ENV_2025_03_0116 | HRV | sativa | sativa | CULTIVATED | Western & Central Europe | WCEUR | TRUE |
| ENV_2025_03_0117 | HRV | sativa | sativa | CULTIVATED | Western & Central Europe | WCEUR | TRUE |
| ENV_2025_03_0118 | HRV | sativa | sativa | CULTIVATED | Western & Central Europe | WCEUR | TRUE |
| ENV_2025_03_0119 | HRV | sativa | sativa | CULTIVATED | Western & Central Europe | WCEUR | TRUE |
| ENV_2025_03_0120 | HRV | sativa | sativa | CULTIVATED | Western & Central Europe | WCEUR | TRUE |
| ENV_2025_03_0121 | ESP | sativa | sativa | WILD | Spain | SPAIN | TRUE |
| ENV_2025_03_0122 | ESP | sativa | sativa | WILD | Spain | SPAIN | TRUE |
| ENV_2025_03_0123 | ESP | sativa | sativa | WILD | Spain | SPAIN | TRUE |
| ENV_2025_03_0124 | ESP | sativa | sativa | WILD | Spain | SPAIN | TRUE |
| ENV_2025_03_0125 | ESP | sativa | sativa | WILD | Spain | SPAIN | TRUE |

| code | country | taxon_passport | taxon_dapc | status | cluster | cluster_short | high_confidence |
|---|---|---|---|---|---|---|---|
| ENV_2025_03_0126 | ESP | sativa | sativa | WILD | Spain | SPAIN | TRUE |
| ENV_2025_03_0128 | ESP | sativa | sativa | WILD | Spain | SPAIN | TRUE |
| ENV_2025_03_0129 | EGY | sativa | sativa | LANDRACE | South Asia & Middle East | SAMEA | TRUE |
| ENV_2025_03_0130 | IRN | sativa | sativa | LANDRACE | Central Asia & Near East | CANEA | TRUE |
| ENV_2025_03_0131 | AFG | sativa | sativa | LANDRACE | Central Asia & Near East | CANEA | TRUE |
| ENV_2025_03_0132 | AFG | sativa | sativa | LANDRACE | Central Asia & Near East | CANEA | TRUE |
| ENV_2025_03_0133 | AFG | sativa | sativa | LANDRACE | Central Asia & Near East | CANEA | TRUE |
| ENV_2025_03_0134 | IRN | sativa | sativa | LANDRACE | Central Asia & Near East | CANEA | TRUE |
| ENV_2025_03_0135 | IRN | sativa | sativa | LANDRACE | Central Asia & Near East | CANEA | TRUE |
| ENV_2025_03_0136 | ESP | sativa | sativa | LANDRACE | South America | SAMER | FALSE |
| ENV_2025_03_0137 | IND | sativa | sativa | LANDRACE | South Asia & Middle East | SAMEA | TRUE |
| ENV_2025_03_0138 | TUR | sativa | sativa | CULTIVATED | Central Asia & Near East | CANEA | TRUE |
| ENV_2025_03_0139 | TUR | sativa | sativa | WILD | Irano-Turanian Region | IRTUR | TRUE |
| ENV_2025_03_0140 | IND | sativa | sativa | WILD | South Asia & Arabian Peninsula | SAARA | TRUE |
| ENV_2025_03_0141 | TUR | sativa | sativa | WILD | Irano-Turanian Region | IRTUR | TRUE |
| ENV_2025_03_0142 | IND | sativa | sativa | WILD | South Asia & Arabian Peninsula | SAARA | TRUE |
| ENV_2025_03_0143 | IND | sativa | sativa | WILD | South Asia & Arabian Peninsula | SAARA | TRUE |
| ENV_2025_03_0144 | IND | sativa | sativa | WILD | South Asia & Arabian Peninsula | SAARA | TRUE |
| ENV_2025_03_0149 | CAN | sativa | sativa | LANDRACE | Scandinavia | SCAND | TRUE |
| ENV_2025_03_0150 | ZAF | sativa | sativa | CULTIVATED | South America | SAMER | TRUE |
| ENV_2025_03_0151 | TJK | sativa | sativa | CULTIVATED | South Asia & Middle East | SAMEA | TRUE |
| ENV_2025_03_0152 | BOL | sativa | sativa | CULTIVATED | South America | SAMER | TRUE |
| ENV_2025_03_0154 | CAN | sativa | sativa | LANDRACE | Southern & Eastern Europe | SEEUR | TRUE |
| ENV_2025_03_0155 | CHL | sativa | sativa | CULTIVATED | South America | SAMER | TRUE |
| ENV_2025_03_0156 | CHL | sativa | sativa | CULTIVATED | South America | SAMER | TRUE |
| ENV_2025_03_0157 | CHL | sativa | sativa | CULTIVATED | South America | SAMER | TRUE |
| ENV_2025_03_0158 | CHL | sativa | sativa | CULTIVATED | South Asia & Middle East | SAMEA | TRUE |
| ENV_2025_03_0159 | MEX | sativa | sativa | CULTIVATED | South America | SAMER | TRUE |
| ENV_2025_03_0160 | MEX | sativa | sativa | LANDRACE | South America | SAMER | TRUE |
| ENV_2025_03_0161 | ITA | sativa | sativa | CULTIVATED | Southern & Eastern Europe | SEEUR | TRUE |
| ENV_2025_03_0163 | FRA | sativa | sativa | CULTIVATED | Western & Central Europe | WCEUR | TRUE |
| ENV_2025_03_0164 | SRB | sativa | sativa | CULTIVATED | Southern & Eastern Europe | SEEUR | TRUE |
| ENV_2025_03_0165 | FRA | sativa | sativa | CULTIVATED | Southern & Eastern Europe | SEEUR | FALSE |
| ENV_2025_03_0166 | CAN | sativa | sativa | CULTIVATED | North America | NAMER | TRUE |
| ENV_2025_03_0167 | FRA | sativa | sativa | CULTIVATED | Western & Central Europe | WCEUR | TRUE |

| code | country | taxon_passport | taxon_dapc | status | cluster | cluster_short | high_confidence |
|---|---|---|---|---|---|---|---|
| ENV_2025_03_0168 | FRA | sativa | sativa | CULTIVATED | Western & Central Europe | WCEUR | FALSE |
| ENV_2025_03_0169 | AFG | sativa | sativa | LANDRACE | Central Asia & Near East | CANEA | TRUE |
| ENV_2025_03_0171 | AFG | sativa | sativa | LANDRACE | Central Asia & Near East | CANEA | TRUE |
| ENV_2025_03_0172 | AFG | sativa | sativa | WILD | Spain | SPAIN | TRUE |
| ENV_2025_03_0174 | IRN | sativa | sativa | LANDRACE | Central Asia & Near East | CANEA | TRUE |
| ENV_2025_03_0176 | TUR | varia | varia | CULTIVATED | Caucasus | CAUCA | TRUE |
| ENV_2025_03_0178 | DEU | sativa | sativa | CULTIVATED | Western & Central Europe | WCEUR | TRUE |
| ENV_2025_03_0179 | HUN | sativa | sativa | CULTIVATED | Western & Central Europe | WCEUR | TRUE |
| ENV_2025_03_0180 | HUN | sativa | sativa | CULTIVATED | Southern & Eastern Europe | SEEUR | TRUE |
| ENV_2025_03_0181 | CAN | sativa | sativa | CULTIVATED | Scandinavia | SCAND | TRUE |
| ENV_2025_03_0183 | CAN | sativa | sativa | CULTIVATED | Southern & Eastern Europe | SEEUR | TRUE |
| ENV_2025_03_0184 | ISR | sativa | sativa | LANDRACE | South Asia & Middle East | SAMEA | TRUE |
| ENV_2025_03_0185 | NOR | NA | sativa | CULTIVATED | Scandinavia | SCAND | FALSE |
| ENV_2025_03_0186 | NOR | NA | sativa | CULTIVATED | Scandinavia | SCAND | TRUE |
| ENV_2025_03_0187 | NOR | NA | sativa | CULTIVATED | Southern & Eastern Europe | SEEUR | TRUE |
| ENV_2025_03_0188 | NOR | NA | sativa | CULTIVATED | Scandinavia | SCAND | TRUE |
| ENV_2025_03_0189 | NOR | NA | sativa | CULTIVATED | Scandinavia | SCAND | TRUE |
| ENV_2025_03_0190 | NOR | NA | sativa | CULTIVATED | Scandinavia | SCAND | TRUE |
| ENV_2025_03_0191 | NOR | NA | sativa | CULTIVATED | Southern & Eastern Europe | SEEUR | FALSE |
| ENV_2025_03_0192 | NOR | NA | sativa | CULTIVATED | Scandinavia | SCAND | TRUE |
| ENV_2025_03_0241 | BOL | sativa | sativa | LANDRACE | South America | SAMER | TRUE |
| ENV_2025_03_0242 | BOL | sativa | sativa | LANDRACE | South America | SAMER | TRUE |
| ENV_2025_03_0243 | BOL | sativa | sativa | CULTIVATED | South America | SAMER | TRUE |
| ENV_2025_03_0244 | BOL | sativa | sativa | CULTIVATED | South America | SAMER | TRUE |
| ENV_2025_03_0247 | PER | sativa | sativa | LANDRACE | South America | SAMER | TRUE |
| ENV_2025_03_0248 | PER | sativa | sativa | LANDRACE | South America | SAMER | TRUE |
| ENV_2025_03_0249 | PER | sativa | sativa | CULTIVATED | South America | SAMER | TRUE |
| ENV_2025_03_0250 | PER | sativa | sativa | CULTIVATED | South America | SAMER | TRUE |
| ENV_2025_03_0251 | PER | sativa | sativa | CULTIVATED | South America | SAMER | TRUE |
| ENV_2025_03_0252 | PER | sativa | sativa | CULTIVATED | South America | SAMER | TRUE |
| ENV_2025_03_0254 | PER | sativa | sativa | CULTIVATED | South America | SAMER | TRUE |
| ENV_2025_03_0255 | PER | sativa | sativa | CULTIVATED | South America | SAMER | TRUE |
| ENV_2025_03_0256 | TKM | sativa | sativa | WILD | Caucasus & Mediterranean Basin | CAUME | FALSE |
| ENV_2025_03_0258 | FRA | sativa | sativa | CULTIVATED | Western & Central Europe | WCEUR | FALSE |
| ENV_2025_03_0259 | FRA | sativa | sativa | CULTIVATED | Western & Central Europe | WCEUR | TRUE |

| code | country | taxon_passport | taxon_dapc | status | cluster | cluster_short | high_confidence |
|---|---|---|---|---|---|---|---|
| ENV_2025_03_0260 | FRA | sativa | sativa | CULTIVATED | Western & Central Europe | WCEUR | TRUE |
| ENV_2025_03_0261 | FRA | sativa | sativa | CULTIVATED | Western & Central Europe | WCEUR | TRUE |
| ENV_2025_03_0262 | FRA | sativa | sativa | CULTIVATED | Western & Central Europe | WCEUR | TRUE |
| ENV_2025_03_0263 | FRA | sativa | sativa | CULTIVATED | Western & Central Europe | WCEUR | FALSE |
| ENV_2025_03_0264 | FRA | sativa | sativa | CULTIVATED | Western & Central Europe | WCEUR | TRUE |
| ENV_2025_03_0265 | NOR | NA | sativa | CULTIVATED | Scandinavia | SCAND | TRUE |
| ENV_2025_03_0266 | NOR | NA | sativa | CULTIVATED | Scandinavia | SCAND | TRUE |
| ENV_2025_03_0267 | NOR | NA | sativa | CULTIVATED | Scandinavia | SCAND | TRUE |
| ENV_2025_03_0268 | NOR | NA | sativa | CULTIVATED | Scandinavia | SCAND | TRUE |
| ENV_2025_03_0269 | NOR | NA | sativa | CULTIVATED | Scandinavia | SCAND | TRUE |
| ENV_2025_03_0270 | NOR | NA | sativa | CULTIVATED | Scandinavia | SCAND | TRUE |
| ENV_2025_03_0271 | NOR | NA | sativa | CULTIVATED | Scandinavia | SCAND | TRUE |
| ENV_2025_03_0272 | NOR | NA | sativa | CULTIVATED | Scandinavia | SCAND | TRUE |
| ENV_2025_03_0275 | BGR | sativa | sativa | CULTIVATED | Southern & Eastern Europe | SEEUR | TRUE |
| ENV_2025_03_0276 | DEU | sativa | sativa | CULTIVATED | Western & Central Europe | WCEUR | TRUE |
| ENV_2025_03_0277 | CHL | sativa | sativa | CULTIVATED | South America | SAMER | TRUE |
| ENV_2025_03_0278 | CHL | sativa | sativa | CULTIVATED | South America | SAMER | TRUE |
| ENV_2025_03_0279 | CHL | sativa | sativa | CULTIVATED | South America | SAMER | TRUE |
| ENV_2025_03_0280 | CHL | sativa | sativa | CULTIVATED | South America | SAMER | TRUE |
| ENV_2025_03_0281 | RUS | sativa | caerulea | UNCERTAIN | Caucasus & Anatolia | CAUAN | TRUE |
| ENV_2025_03_0283 | FRA | sativa | falcata | UNCERTAIN | Europe | EUROP | TRUE |
| ENV_2025_03_0284 | GBR | sativa | sativa | CULTIVATED | Southern & Eastern Europe | SEEUR | TRUE |
| ENV_2025_03_0285 | GBR | sativa | sativa | CULTIVATED | Southern & Eastern Europe | SEEUR | TRUE |
| ENV_2025_03_0286 | GBR | sativa | sativa | CULTIVATED | Southern & Eastern Europe | SEEUR | TRUE |
| ENV_2025_03_0287 | FRA | sativa | sativa | LANDRACE | Western & Central Europe | WCEUR | TRUE |
| ENV_2025_03_0288 | FRA | sativa | sativa | LANDRACE | Southern & Eastern Europe | SEEUR | TRUE |
| ENV_2025_03_0296 | HUN | sativa | sativa | CULTIVATED | Southern & Eastern Europe | SEEUR | TRUE |
| ENV_2025_03_0297 | HUN | sativa | sativa | CULTIVATED | Southern & Eastern Europe | SEEUR | TRUE |
| ENV_2025_03_0298 | HUN | sativa | sativa | CULTIVATED | Southern & Eastern Europe | SEEUR | TRUE |
| ENV_2025_03_0299 | HUN | sativa | sativa | CULTIVATED | Southern & Eastern Europe | SEEUR | TRUE |
| ENV_2025_03_0300 | HUN | sativa | sativa | CULTIVATED | Southern & Eastern Europe | SEEUR | TRUE |
| ENV_2025_03_0301 | HUN | sativa | sativa | CULTIVATED | Southern & Eastern Europe | SEEUR | TRUE |
| ENV_2025_03_0302 | CAN | sativa | sativa | CULTIVATED | Southern & Eastern Europe | SEEUR | FALSE |
| ENV_2025_03_0303 | CAN | sativa | sativa | CULTIVATED | Western & Central Europe | WCEUR | TRUE |
| ENV_2025_03_0304 | FRA | sativa | sativa | CULTIVATED | Western & Central Europe | WCEUR | TRUE |

| code | country | taxon_passport | taxon_dapc | status | cluster | cluster_short | high_confidence |
|---|---|---|---|---|---|---|---|
| ENV_2025_03_0305 | ESP | sativa | sativa | WILD | Spain | SPAIN | TRUE |
| ENV_2025_03_0306 | ESP | sativa | sativa | WILD | Spain | SPAIN | TRUE |
| ENV_2025_03_0307 | ESP | sativa | sativa | WILD | Spain | SPAIN | TRUE |
| ENV_2025_03_0308 | ESP | sativa | sativa | WILD | Spain | SPAIN | TRUE |
| ENV_2025_03_0309 | ESP | sativa | sativa | WILD | Spain | SPAIN | TRUE |
| ENV_2025_03_0310 | ESP | sativa | sativa | WILD | Spain | SPAIN | TRUE |
| ENV_2025_03_0311 | ESP | sativa | sativa | WILD | Spain | SPAIN | TRUE |
| ENV_2025_03_0312 | ESP | sativa | sativa | WILD | Spain | SPAIN | TRUE |
| ENV_2025_03_0313 | ESP | sativa | sativa | WILD | Spain | SPAIN | TRUE |
| ENV_2025_03_0314 | ESP | sativa | sativa | WILD | Spain | SPAIN | TRUE |
| ENV_2025_03_0315 | ESP | sativa | sativa | WILD | Spain | SPAIN | TRUE |
| ENV_2025_03_0316 | ESP | sativa | sativa | WILD | Spain | SPAIN | TRUE |
| ENV_2025_03_0317 | ESP | sativa | sativa | WILD | Caucasus & Mediterranean Basin | CAUME | TRUE |
| ENV_2025_03_0318 | ESP | sativa | sativa | WILD | Caucasus & Mediterranean Basin | CAUME | TRUE |
| ENV_2025_03_0319 | FRA | sativa | sativa | CULTIVATED | Western & Central Europe | WCEUR | TRUE |
| ENV_2025_03_0320 | CAN | sativa | sativa | CULTIVATED | North America | NAMER | TRUE |
| ENV_2025_03_0321 | IRN | sativa | sativa | CULTIVATED | Central Asia & Near East | CANEA | TRUE |
| ENV_2025_03_0322 | IRN | sativa | sativa | LANDRACE | Central Asia & Near East | CANEA | TRUE |
| ENV_2025_03_0323 | AFG | sativa | sativa | LANDRACE | Central Asia & Near East | CANEA | TRUE |
| ENV_2025_03_0325 | IRN | sativa | sativa | LANDRACE | Central Asia & Near East | CANEA | TRUE |
| ENV_2025_03_0326 | ARG | sativa | sativa | LANDRACE | South America | SAMER | TRUE |
| ENV_2025_03_0327 | ESP | sativa | sativa | LANDRACE | Central Asia & Near East | CANEA | TRUE |
| ENV_2025_03_0328 | ESP | sativa | sativa | CULTIVATED | Central Asia & Near East | CANEA | TRUE |
| ENV_2025_03_0329 | RUS | sativa | falcata | UNCERTAIN | Northern Eurasia | NEURA | TRUE |
| ENV_2025_03_0330 | RUS | sativa | falcata | UNCERTAIN | Northern Eurasia | NEURA | TRUE |
| ENV_2025_03_0331 | FRA | sativa | falcata | UNCERTAIN | Europe | EUROP | TRUE |
| ENV_2025_03_0332 | FRA | sativa | sativa | LANDRACE | Western & Central Europe | WCEUR | TRUE |
| ENV_2025_03_0333 | DEU | sativa | sativa | CULTIVATED | Southern & Eastern Europe | SEEUR | TRUE |
| ENV_2025_03_0334 | IRN | sativa | sativa | CULTIVATED | Central Asia & Near East | CANEA | TRUE |
| ENV_2025_03_0335 | ARG | sativa | sativa | LANDRACE | South America | SAMER | TRUE |
| ENV_2025_03_0336 | IND | sativa | sativa | LANDRACE | South Asia & Middle East | SAMEA | TRUE |
| ENV_2025_03_0337 | EGY | sativa | sativa | LANDRACE | South Asia & Middle East | SAMEA | TRUE |
| ENV_2025_03_0338 | EGY | sativa | sativa | LANDRACE | South Asia & Middle East | SAMEA | TRUE |
| ENV_2025_03_0340 | YEM | sativa | sativa | LANDRACE | South Asia & Middle East | SAMEA | TRUE |
| ENV_2025_03_0341 | YEM | sativa | sativa | LANDRACE | South Asia & Middle East | SAMEA | TRUE |

| code | country | taxon_passport | taxon_dapc | status | cluster | cluster_short | high_confidence |
| --- | --- | --- | --- | --- | --- | --- | --- |
| ENV_2025_03_0342 | PAK | sativa | sativa | LANDRACE | Central Asia & Near East | CANEA | TRUE |
| ENV_2025_03_0343 | PAK | sativa | sativa | LANDRACE | Central Asia & Near East | CANEA | TRUE |
| ENV_2025_03_0345 | MEX | sativa | sativa | CULTIVATED | South America | SAMER | TRUE |
| ENV_2025_03_0346 | ARG | sativa | sativa | CULTIVATED | South America | SAMER | TRUE |
| ENV_2025_03_0347 | ARG | sativa | sativa | LANDRACE | South America | SAMER | TRUE |
| ENV_2025_03_0348 | ARG | sativa | sativa | CULTIVATED | South America | SAMER | TRUE |
| ENV_2025_03_0349 | ARG | sativa | sativa | CULTIVATED | South America | SAMER | TRUE |
| ENV_2025_03_0350 | ARG | sativa | sativa | LANDRACE | South America | SAMER | TRUE |
| ENV_2025_03_0351 | EGY | sativa | sativa | WILD | South Asia & Arabian Peninsula | SAARA | TRUE |
| ENV_2025_03_0352 | EGY | sativa | sativa | LANDRACE | South Asia & Middle East | SAMEA | TRUE |
| ENV_2025_03_0354 | CAN | caerulea | caerulea | WILD | Caucasus & Anatolia | CAUAN | TRUE |
| ENV_2025_03_0361 | NOR | NA | sativa | CULTIVATED | Scandinavia | SCAND | TRUE |
| ENV_2025_03_0362 | NOR | NA | sativa | CULTIVATED | Scandinavia | SCAND | TRUE |
| ENV_2025_03_0363 | NOR | NA | sativa | CULTIVATED | Scandinavia | SCAND | TRUE |
| ENV_2025_03_0364 | NOR | NA | sativa | CULTIVATED | Scandinavia | SCAND | TRUE |
| ENV_2025_03_0365 | NOR | NA | sativa | CULTIVATED | Scandinavia | SCAND | TRUE |
| ENV_2025_03_0366 | NOR | NA | sativa | CULTIVATED | Scandinavia | SCAND | TRUE |
| ENV_2025_03_0367 | NOR | NA | sativa | CULTIVATED | Scandinavia | SCAND | TRUE |
| ENV_2025_03_0368 | NOR | NA | sativa | CULTIVATED | Scandinavia | SCAND | TRUE |
| ENV_2025_03_0377 | TJK | sativa | sativa | CULTIVATED | Central Asia & Near East | CANEA | TRUE |
| ENV_2025_03_0378 | AZE | sativa | sativa | CULTIVATED | Central Asia & Near East | CANEA | TRUE |
| ENV_2025_03_0379 | ARM | varia | sativa | WILD | Caucasus & Mediterranean Basin | CAUME | TRUE |
| ENV_2025_03_0383 | IRN | falcata | falcata | LANDRACE | Europe | EUROP | TRUE |
| ENV_2025_03_0385 | CAN | sativa | sativa | CULTIVATED | Scandinavia | SCAND | TRUE |
| ENV_2025_03_0386 | CAN | sativa | sativa | CULTIVATED | Western & Central Europe | WCEUR | FALSE |
| ENV_2025_03_0388 | CAN | sativa | sativa | CULTIVATED | North America | NAMER | TRUE |
| ENV_2025_03_0390 | HUN | sativa | sativa | CULTIVATED | Southern & Eastern Europe | SEEUR | TRUE |
| ENV_2025_03_0392 | HUN | sativa | sativa | CULTIVATED | Southern & Eastern Europe | SEEUR | FALSE |
| ENV_2025_03_0393 | ITA | sativa | sativa | CULTIVATED | Southern & Eastern Europe | SEEUR | TRUE |
| ENV_2025_03_0394 | CAN | sativa | sativa | CULTIVATED | Southern & Eastern Europe | SEEUR | TRUE |
| ENV_2025_03_0395 | ITA | sativa | sativa | CULTIVATED | Southern & Eastern Europe | SEEUR | TRUE |
| ENV_2025_03_0396 | CAN | sativa | sativa | CULTIVATED | North America | NAMER | TRUE |
| ENV_2025_03_0397 | FRA | sativa | sativa | CULTIVATED | Western & Central Europe | WCEUR | TRUE |
| ENV_2025_03_0398 | FRA | NA | falcata | CULTIVATED | Europe | EUROP | TRUE |
| ENV_2025_03_0399 | FRA | sativa | sativa | CULTIVATED | Western & Central Europe | WCEUR | TRUE |

| code | country | taxon_passport | taxon_dapc | status | cluster | cluster_short | high_confidence |
|---|---|---|---|---|---|---|---|
| ENV_2025_03_0400 | CAN | sativa | sativa | CULTIVATED | Scandinavia | SCAND | TRUE |
| ENV_2025_03_0401 | ESP | sativa | sativa | WILD | Spain | SPAIN | TRUE |
| ENV_2025_03_0402 | ESP | sativa | sativa | WILD | Spain | SPAIN | TRUE |
| ENV_2025_03_0403 | ESP | sativa | sativa | WILD | Spain | SPAIN | FALSE |
| ENV_2025_03_0404 | ESP | sativa | sativa | WILD | Spain | SPAIN | TRUE |
| ENV_2025_03_0405 | ESP | sativa | sativa | WILD | Spain | SPAIN | TRUE |
| ENV_2025_03_0406 | ESP | sativa | sativa | WILD | Spain | SPAIN | TRUE |
| ENV_2025_03_0407 | ESP | sativa | sativa | WILD | Spain | SPAIN | TRUE |
| ENV_2025_03_0408 | ESP | sativa | sativa | WILD | Spain | SPAIN | TRUE |
| ENV_2025_03_0409 | FRA | sativa | sativa | CULTIVATED | Western & Central Europe | WCEUR | TRUE |
| ENV_2025_03_0410 | FRA | sativa | sativa | CULTIVATED | Western & Central Europe | WCEUR | TRUE |
| ENV_2025_03_0411 | FRA | sativa | sativa | CULTIVATED | Western & Central Europe | WCEUR | TRUE |
| ENV_2025_03_0412 | CAN | sativa | sativa | CULTIVATED | Western & Central Europe | WCEUR | FALSE |
| ENV_2025_03_0413 | FRA | sativa | sativa | CULTIVATED | Western & Central Europe | WCEUR | TRUE |
| ENV_2025_03_0414 | FRA | sativa | sativa | CULTIVATED | Western & Central Europe | WCEUR | TRUE |
| ENV_2025_03_0415 | FRA | sativa | sativa | CULTIVATED | South Asia & Middle East | SAMEA | TRUE |
| ENV_2025_03_0416 | HRV | sativa | sativa | CULTIVATED | Western & Central Europe | WCEUR | TRUE |
| ENV_2025_03_0417 | ARG | sativa | sativa | CULTIVATED | South America | SAMER | TRUE |
| ENV_2025_03_0418 | MEX | sativa | sativa | LANDRACE | Southern & Eastern Europe | SEEUR | FALSE |
| ENV_2025_03_0419 | MEX | sativa | sativa | LANDRACE | South America | SAMER | TRUE |
| ENV_2025_03_0420 | MEX | sativa | sativa | CULTIVATED | South Asia & Middle East | SAMEA | TRUE |
| ENV_2025_03_0421 | ARM | sativa | sativa | CULTIVATED | Central Asia & Near East | CANEA | TRUE |
| ENV_2025_03_0422 | AZE | sativa | sativa | CULTIVATED | Southern & Eastern Europe | SEEUR | TRUE |
| ENV_2025_03_0423 | TJK | sativa | sativa | LANDRACE | South Asia & Middle East | SAMEA | TRUE |
| ENV_2025_03_0424 | DNK | sativa | sativa | LANDRACE | Western & Central Europe | WCEUR | TRUE |
| ENV_2025_03_0425 | GRC | sativa | sativa | LANDRACE | Southern & Eastern Europe | SEEUR | TRUE |
| ENV_2025_03_0426 | PER | sativa | sativa | LANDRACE | South America | SAMER | TRUE |
| ENV_2025_03_0427 | AFG | sativa | sativa | WILD | South Asia & Arabian Peninsula | SAARA | TRUE |
| ENV_2025_03_0428 | AFG | sativa | sativa | CULTIVATED | Central Asia & Near East | CANEA | TRUE |
| ENV_2025_03_0429 | AFG | sativa | sativa | CULTIVATED | Central Asia & Near East | CANEA | TRUE |
| ENV_2025_03_0430 | AFG | sativa | sativa | WILD | South Asia & Arabian Peninsula | SAARA | TRUE |
| ENV_2025_03_0431 | AFG | sativa | sativa | WILD | South Asia & Arabian Peninsula | SAARA | TRUE |
| ENV_2025_03_0432 | AFG | sativa | sativa | LANDRACE | Central Asia & Near East | CANEA | TRUE |
| ENV_2025_03_0434 | MEX | sativa | sativa | LANDRACE | South America | SAMER | FALSE |
| ENV_2025_03_0437 | ESP | sativa | sativa | LANDRACE | Central Asia & Near East | CANEA | TRUE |

| code | country | taxon_passport | taxon_dapc | status | cluster | cluster_short | high_confidence |
|---|---|---|---|---|---|---|---|
| ENV_2025_03_0439 | MEX | sativa | sativa | LANDRACE | South America | SAMER | TRUE |
| ENV_2025_03_0440 | MEX | sativa | sativa | LANDRACE | South America | SAMER | TRUE |
| ENV_2025_03_0441 | PER | sativa | sativa | CULTIVATED | South America | SAMER | TRUE |
| ENV_2025_03_0442 | PER | sativa | sativa | CULTIVATED | South America | SAMER | TRUE |
| ENV_2025_03_0443 | PER | sativa | sativa | CULTIVATED | South America | SAMER | TRUE |
| ENV_2025_03_0444 | PER | sativa | sativa | LANDRACE | South America | SAMER | TRUE |
| ENV_2025_03_0445 | PER | sativa | sativa | LANDRACE | South America | SAMER | TRUE |
| ENV_2025_03_0446 | PER | sativa | sativa | LANDRACE | South America | SAMER | TRUE |
| ENV_2025_03_0447 | PER | sativa | sativa | CULTIVATED | South America | SAMER | TRUE |
| ENV_2025_03_0448 | PER | sativa | sativa | CULTIVATED | South America | SAMER | TRUE |
| ENV_2025_03_0449 | NOR | NA | sativa | CULTIVATED | Scandinavia | SCAND | TRUE |
| ENV_2025_03_0450 | NOR | NA | sativa | CULTIVATED | Scandinavia | SCAND | TRUE |
| ENV_2025_03_0451 | NOR | NA | sativa | CULTIVATED | Scandinavia | SCAND | TRUE |
| ENV_2025_03_0452 | NOR | NA | sativa | CULTIVATED | Scandinavia | SCAND | TRUE |
| ENV_2025_03_0453 | NOR | NA | sativa | CULTIVATED | Scandinavia | SCAND | TRUE |
| ENV_2025_03_0454 | NOR | NA | sativa | CULTIVATED | Scandinavia | SCAND | TRUE |
| ENV_2025_03_0455 | NOR | NA | sativa | CULTIVATED | Scandinavia | SCAND | TRUE |
| ENV_2025_03_0456 | NOR | NA | sativa | CULTIVATED | Scandinavia | SCAND | TRUE |
| ENV_2025_03_0460 | PAK | sativa | sativa | WILD | Irano-Turanian Region | IRTUR | TRUE |
| ENV_2025_03_0461 | SWE | sativa | sativa | LANDRACE | South America | SAMER | TRUE |
| ENV_2025_03_0462 | ARM | sativa | sativa | CULTIVATED | Central Asia & Near East | CANEA | TRUE |
| ENV_2025_03_0463 | TJK | sativa | sativa | WILD | Irano-Turanian Region | IRTUR | TRUE |
| ENV_2025_03_0464 | TJK | sativa | sativa | WILD | Irano-Turanian Region | IRTUR | TRUE |
| ENV_2025_03_0465 | DEU | sativa | sativa | CULTIVATED | Scandinavia | SCAND | FALSE |
| ENV_2025_03_0466 | USA | sativa | falcata | CULTIVATED | Central Asia I | CASIA1 | TRUE |
| ENV_2025_03_0467 | IRQ | sativa | sativa | WILD | Irano-Turanian Region | IRTUR | TRUE |
| ENV_2025_03_0470 | AFG | sativa | sativa | LANDRACE | Central Asia & Near East | CANEA | TRUE |
| ENV_2025_03_0471 | TUR | sativa | sativa | CULTIVATED | South Asia & Middle East | SAMEA | TRUE |
| ENV_2025_03_0472 | TUR | sativa | sativa | CULTIVATED | Southern & Eastern Europe | SEEUR | TRUE |
| ENV_2025_03_0473 | TJK | sativa | sativa | LANDRACE | Central Asia & Near East | CANEA | TRUE |
| ENV_2025_03_0474 | TJK | sativa | sativa | LANDRACE | Central Asia & Near East | CANEA | TRUE |
| ENV_2025_03_0475 | TJK | sativa | sativa | LANDRACE | Central Asia & Near East | CANEA | TRUE |
| ENV_2025_03_0476 | ARM | sativa | caerulea | CULTIVATED | Caucasus & Anatolia | CAUAN | TRUE |
| ENV_2025_03_0477 | TJK | sativa | sativa | CULTIVATED | Central Asia & Near East | CANEA | TRUE |
| ENV_2025_03_0478 | TJK | sativa | sativa | CULTIVATED | Central Asia & Near East | CANEA | TRUE |

| code | country | taxon_passport | taxon_dapc | status | cluster | cluster_short | high_confidence |
|---|---|---|---|---|---|---|---|
| ENV_2025_03_0479 | TJK | sativa | sativa | CULTIVATED | Central Asia & Near East | CANEA | TRUE |
| ENV_2025_03_0480 | TJK | sativa | sativa | CULTIVATED | Central Asia & Near East | CANEA | TRUE |
| ENV_2025_03_0481 | RUS | falcata | falcata | CULTIVATED | Central Asia II | CASIA2 | FALSE |
| ENV_2025_03_0482 | JPN | sativa | sativa | CULTIVATED | Southern & Eastern Europe | SEEUR | TRUE |
| ENV_2025_03_0483 | JPN | sativa | sativa | CULTIVATED | South Asia & Middle East | SAMEA | TRUE |
| ENV_2025_03_0484 | JPN | sativa | sativa | CULTIVATED | South Asia & Middle East | SAMEA | TRUE |
| ENV_2025_03_0485 | JPN | sativa | sativa | CULTIVATED | Western & Central Europe | WCEUR | TRUE |
| ENV_2025_03_0486 | JPN | sativa | sativa | CULTIVATED | South America | SAMER | TRUE |
| ENV_2025_03_0487 | JPN | sativa | sativa | CULTIVATED | Western & Central Europe | WCEUR | TRUE |
| ENV_2025_03_0488 | JPN | sativa | sativa | CULTIVATED | South America | SAMER | TRUE |
| ENV_2025_03_0490 | TJK | sativa | sativa | WILD | Irano-Turanian Region | IRTUR | TRUE |
| ENV_2025_03_0495 | CAN | sativa | sativa | CULTIVATED | Scandinavia | SCAND | TRUE |
| ENV_2025_03_0496 | CAN | sativa | sativa | CULTIVATED | Southern & Eastern Europe | SEEUR | FALSE |
| ENV_2025_03_0497 | ESP | sativa | sativa | WILD | Spain | SPAIN | TRUE |
| ENV_2025_03_0498 | ESP | sativa | sativa | WILD | Spain | SPAIN | TRUE |
| ENV_2025_03_0499 | ESP | sativa | sativa | WILD | Spain | SPAIN | TRUE |
| ENV_2025_03_0500 | ESP | sativa | sativa | WILD | Spain | SPAIN | TRUE |
| ENV_2025_03_0501 | ESP | sativa | sativa | WILD | Spain | SPAIN | TRUE |
| ENV_2025_03_0502 | ESP | sativa | sativa | WILD | Spain | SPAIN | TRUE |
| ENV_2025_03_0503 | ESP | sativa | sativa | WILD | Spain | SPAIN | TRUE |
| ENV_2025_03_0504 | ESP | sativa | sativa | WILD | Spain | SPAIN | TRUE |
| ENV_2025_03_0505 | CHN | sativa | sativa | CULTIVATED | East Asia | EASIA | TRUE |
| ENV_2025_03_0506 | CHN | sativa | sativa | CULTIVATED | East Asia | EASIA | TRUE |
| ENV_2025_03_0507 | CHN | sativa | sativa | CULTIVATED | East Asia | EASIA | TRUE |
| ENV_2025_03_0508 | CHN | sativa | sativa | CULTIVATED | East Asia | EASIA | TRUE |
| ENV_2025_03_0509 | CHN | sativa | sativa | CULTIVATED | East Asia | EASIA | TRUE |
| ENV_2025_03_0510 | CHN | sativa | sativa | CULTIVATED | East Asia | EASIA | TRUE |
| ENV_2025_03_0511 | BEL | sativa | sativa | CULTIVATED | Western & Central Europe | WCEUR | TRUE |
| ENV_2025_03_0512 | FRA | sativa | sativa | CULTIVATED | Western & Central Europe | WCEUR | TRUE |
| ENV_2025_03_0513 | IRQ | sativa | sativa | LANDRACE | South America | SAMER | FALSE |
| ENV_2025_03_0514 | IND | sativa | sativa | LANDRACE | South Asia & Middle East | SAMEA | TRUE |
| ENV_2025_03_0517 | DNK | sativa | sativa | LANDRACE | Western & Central Europe | WCEUR | TRUE |
| ENV_2025_03_0518 | AFG | sativa | sativa | WILD | Caucasus & Mediterranean Basin | CAUME | TRUE |
| ENV_2025_03_0519 | AFG | sativa | sativa | WILD | South Asia & Arabian Peninsula | SAARA | TRUE |
| ENV_2025_03_0520 | AFG | sativa | sativa | WILD | Irano-Turanian Region | IRTUR | TRUE |

| code | country | taxon_passport | taxon_dapc | status | cluster | cluster_short | high_confidence |
|---|---|---|---|---|---|---|---|
| ENV_2025_03_0521 | IND | sativa | sativa | LANDRACE | South Asia & Middle East | SAMEA | TRUE |
| ENV_2025_03_0522 | IND | sativa | sativa | LANDRACE | South Asia & Middle East | SAMEA | TRUE |
| ENV_2025_03_0523 | IND | sativa | sativa | LANDRACE | South Asia & Middle East | SAMEA | TRUE |
| ENV_2025_03_0524 | IND | sativa | sativa | LANDRACE | South Asia & Middle East | SAMEA | TRUE |
| ENV_2025_03_0525 | IND | sativa | sativa | LANDRACE | Central Asia & Near East | CANEA | TRUE |
| ENV_2025_03_0526 | IND | sativa | sativa | LANDRACE | South Asia & Middle East | SAMEA | TRUE |
| ENV_2025_03_0527 | PRT | sativa | sativa | CULTIVATED | Southern & Eastern Europe | SEEUR | FALSE |
| ENV_2025_03_0528 | PRT | sativa | sativa | CULTIVATED | Southern & Eastern Europe | SEEUR | TRUE |
| ENV_2025_03_0554 | FRA | sativa | sativa | CULTIVATED | Western & Central Europe | WCEUR | FALSE |
| ENV_2025_03_0555 | FRA | sativa | sativa | CULTIVATED | Western & Central Europe | WCEUR | TRUE |
| ENV_2025_03_0556 | FRA | varia | sativa | CULTIVATED | Western & Central Europe | WCEUR | TRUE |
| ENV_2025_03_0557 | FRA | sativa | sativa | CULTIVATED | Western & Central Europe | WCEUR | FALSE |
| ENV_2025_03_0558 | FRA | sativa | sativa | CULTIVATED | Western & Central Europe | WCEUR | TRUE |
| ENV_2025_03_0559 | FRA | sativa | sativa | CULTIVATED | Southern & Eastern Europe | SEEUR | TRUE |
| ENV_2025_03_0560 | FRA | sativa | sativa | CULTIVATED | Southern & Eastern Europe | SEEUR | TRUE |
| ENV_2025_03_0561 | NOR | NA | sativa | CULTIVATED | Scandinavia | SCAND | TRUE |
| ENV_2025_03_0562 | NOR | NA | sativa | CULTIVATED | Scandinavia | SCAND | TRUE |
| ENV_2025_03_0563 | NOR | NA | sativa | CULTIVATED | Scandinavia | SCAND | TRUE |
| ENV_2025_03_0564 | NOR | NA | sativa | CULTIVATED | Scandinavia | SCAND | TRUE |
| ENV_2025_03_0569 | NOR | NA | sativa | CULTIVATED | Scandinavia | SCAND | TRUE |
| ENV_2025_03_0570 | NOR | NA | sativa | CULTIVATED | Scandinavia | SCAND | TRUE |
| ENV_2025_03_0571 | NOR | NA | sativa | CULTIVATED | Scandinavia | SCAND | TRUE |
| ENV_2025_03_0572 | NOR | NA | sativa | CULTIVATED | Scandinavia | SCAND | TRUE |
| ENV_2025_03_0573 | NOR | NA | sativa | CULTIVATED | Scandinavia | SCAND | TRUE |
| ENV_2025_03_0574 | NOR | NA | sativa | CULTIVATED | Scandinavia | SCAND | TRUE |
| ENV_2025_03_0575 | NOR | NA | sativa | CULTIVATED | Scandinavia | SCAND | TRUE |
| ENV_2025_03_0576 | NOR | NA | sativa | CULTIVATED | Scandinavia | SCAND | TRUE |
| ENV_2025_04_0017 | PER | sativa | sativa | CULTIVATED | Southern & Eastern Europe | SEEUR | FALSE |
| ENV_2025_04_0018 | DZA | sativa | sativa | LANDRACE | South Asia & Middle East | SAMEA | TRUE |
| ENV_2025_04_0023 | LBN | sativa | sativa | WILD | Caucasus & Mediterranean Basin | CAUME | TRUE |
| ENV_2025_04_0024 | RUS | sativa | sativa | WILD | Caucasus & Mediterranean Basin | CAUME | TRUE |
| ENV_2025_04_0025 | IRN | sativa | sativa | LANDRACE | Central Asia & Near East | CANEA | TRUE |
| ENV_2025_04_0027 | CHN | sativa | sativa | CULTIVATED | East Asia | EASIA | TRUE |
| ENV_2025_04_0028 | AZE | sativa | sativa | LANDRACE | Southern & Eastern Europe | SEEUR | TRUE |
| ENV_2025_04_0029 | IRN | sativa | sativa | WILD | South Asia & Arabian Peninsula | SAARA | TRUE |

| code | country | taxon_passport | taxon_dapc | status | cluster | cluster_short | high_confidence |
|---|---|---|---|---|---|---|---|
| ENV_2025_04_0030 | PAK | sativa | sativa | WILD | South Asia & Arabian Peninsula | SAARA | TRUE |
| ENV_2025_04_0031 | AZE | caerulea | caerulea | WILD | Caucasus & Anatolia | CAUAN | TRUE |
| ENV_2025_04_0032 | IND | sativa | sativa | WILD | South Asia & Arabian Peninsula | SAARA | TRUE |
| ENV_2025_04_0035 | RUS | sativa | sativa | WILD | Irano-Turanian Region | IRTUR | FALSE |
| ENV_2025_04_0037 | CHN | sativa | sativa | CULTIVATED | East Asia | EASIA | TRUE |
| ENV_2025_04_0039 | CHN | varia | sativa | CULTIVATED | East Asia | EASIA | TRUE |
| ENV_2025_04_0040 | SYR | sativa | sativa | CULTIVATED | Central Asia & Near East | CANEA | TRUE |
| ENV_2025_04_0041 | USA | sativa | sativa | LANDRACE | South America | SAMER | TRUE |
| ENV_2025_04_0042 | AUS | varia | sativa | CULTIVATED | East Asia | EASIA | TRUE |
| ENV_2025_04_0043 | AZE | sativa | sativa | LANDRACE | Southern & Eastern Europe | SEEUR | TRUE |
| ENV_2025_04_0044 | CHL | sativa | sativa | LANDRACE | South Asia & Middle East | SAMEA | TRUE |
| ENV_2025_04_0045 | TUN | sativa | sativa | WILD | Caucasus & Mediterranean Basin | CAUME | TRUE |
| ENV_2025_04_0046 | RUS | sativa | sativa | WILD | Irano-Turanian Region | IRTUR | TRUE |
| ENV_2025_04_0047 | CHN | sativa | sativa | CULTIVATED | East Asia | EASIA | TRUE |
| ENV_2025_04_0048 | RUS | sativa | sativa | CULTIVATED | Southern & Eastern Europe | SEEUR | TRUE |
| ENV_2025_04_0049 | PER | sativa | sativa | CULTIVATED | South America | SAMER | TRUE |
| ENV_2025_04_0050 | URY | sativa | sativa | CULTIVATED | Southern & Eastern Europe | SEEUR | TRUE |
| ENV_2025_04_0051 | TUR | sativa | sativa | CULTIVATED | South Asia & Middle East | SAMEA | FALSE |
| ENV_2025_04_0052 | ITA | sativa | sativa | CULTIVATED | Southern & Eastern Europe | SEEUR | TRUE |
| ENV_2025_04_0053 | CHL | sativa | sativa | CULTIVATED | South Asia & Middle East | SAMEA | TRUE |
| ENV_2025_04_0054 | CYP | sativa | sativa | WILD | Caucasus & Mediterranean Basin | CAUME | TRUE |
| ENV_2025_04_0055 | AFG | sativa | sativa | LANDRACE | Central Asia & Near East | CANEA | TRUE |
| ENV_2025_04_0056 | IND | sativa | sativa | CULTIVATED | South Asia & Middle East | SAMEA | TRUE |
| ENV_2025_04_0065 | GEO | varia | varia | WILD | Caucasus | CAUCA | TRUE |
| ENV_2025_04_0066 | AZE | caerulea | caerulea | WILD | Caucasus & Anatolia | CAUAN | TRUE |
| ENV_2025_04_0068 | TUR | caerulea | caerulea | UNCERTAIN | Caucasus & Anatolia | CAUAN | TRUE |
| ENV_2025_04_0071 | AZE | caerulea | caerulea | WILD | Caucasus & Anatolia | CAUAN | TRUE |
| ENV_2025_04_0072 | AZE | caerulea | caerulea | WILD | Caucasus & Anatolia | CAUAN | TRUE |
| ENV_2025_04_0081 | AZE | caerulea | caerulea | WILD | Caucasus & Anatolia | CAUAN | TRUE |
| ENV_2025_04_0082 | RUS | falcata | falcata | WILD | Central Asia II | CASIA2 | TRUE |
| ENV_2025_04_0084 | AUS | sativa | sativa | CULTIVATED | South Asia & Middle East | SAMEA | TRUE |
| ENV_2025_04_0086 | IRN | sativa | sativa | WILD | Irano-Turanian Region | IRTUR | TRUE |
| ENV_2025_04_0087 | AZE | caerulea | sativa | WILD | Irano-Turanian Region | IRTUR | TRUE |
| ENV_2025_04_0088 | ESP | sativa | sativa | CULTIVATED | South Asia & Middle East | SAMEA | TRUE |
| ENV_2025_04_0089 | KAZ | falcata | falcata | WILD | Central Asia II | CASIA2 | TRUE |

| code | country | taxon_passport | taxon_dapc | status | cluster | cluster_short | high_confidence |
|---|---|---|---|---|---|---|---|
| ENV_2025_04_0091 | KAZ | caerulea | caerulea | WILD | Caucasus & Anatolia | CAUAN | TRUE |
| ENV_2025_04_0092 | KAZ | falcata | falcata | WILD | Central Asia I | CASIA1 | FALSE |
| ENV_2025_04_0093 | SWE | sativa | sativa | CULTIVATED | Western & Central Europe | WCEUR | TRUE |
| ENV_2025_04_0094 | IRN | sativa | sativa | LANDRACE | Central Asia & Near East | CANEA | TRUE |
| ENV_2025_04_0095 | KAZ | varia | varia | WILD | Central Asia II | CASIA2 | TRUE |
| ENV_2025_04_0098 | SAU | sativa | sativa | CULTIVATED | South Asia & Middle East | SAMEA | TRUE |
| ENV_2025_04_0101 | OMN | sativa | sativa | WILD | South Asia & Arabian Peninsula | SAARA | TRUE |
| ENV_2025_04_0102 | IND | falcata | varia | LANDRACE | Central Asia I | CASIA1 | TRUE |
| ENV_2025_04_0104 | RUS | sativa | sativa | WILD | Irano-Turanian Region | IRTUR | FALSE |
| ENV_2025_04_0121 | RUS | varia | sativa | WILD | Caucasus & Mediterranean Basin | CAUME | TRUE |
| ENV_2025_04_0123 | PER | sativa | sativa | CULTIVATED | South America | SAMER | FALSE |
| ENV_2025_04_0124 | RUS | varia | sativa | WILD | Caucasus & Mediterranean Basin | CAUME | TRUE |
| ENV_2025_04_0126 | UKR | falcata | falcata | WILD | Central Asia II | CASIA2 | TRUE |
| ENV_2025_04_0127 | TUR | caerulea | caerulea | WILD | Caucasus & Anatolia | CAUAN | TRUE |
| ENV_2025_04_0128 | KAZ | falcata | falcata | WILD | Central Asia II | CASIA2 | FALSE |
| ENV_2025_04_0129 | TUN | sativa | sativa | CULTIVATED | South Asia & Middle East | SAMEA | TRUE |
| ENV_2025_04_0131 | PER | sativa | sativa | CULTIVATED | South America | SAMER | TRUE |
| ENV_2025_04_0132 | KAZ | varia | varia | WILD | Central Asia II | CASIA2 | TRUE |
| ENV_2025_04_0133 | KAZ | varia | varia | WILD | Central Asia I | CASIA1 | TRUE |
| ENV_2025_04_0134 | CHN | sativa | sativa | CULTIVATED | East Asia | EASIA | TRUE |
| ENV_2025_04_0135 | IRN | caerulea | caerulea | WILD | Caucasus & Anatolia | CAUAN | TRUE |
| ENV_2025_04_0137 | RUS | sativa | sativa | CULTIVATED | Western & Central Europe | WCEUR | FALSE |
| ENV_2025_04_0138 | IRN | sativa | sativa | LANDRACE | Central Asia & Near East | CANEA | TRUE |
| ENV_2025_04_0140 | CHN | varia | sativa | CULTIVATED | East Asia | EASIA | TRUE |
| ENV_2025_04_0141 | KAZ | falcata | falcata | WILD | Central Asia II | CASIA2 | TRUE |
| ENV_2025_04_0143 | AZE | sativa | sativa | WILD | Caucasus & Mediterranean Basin | CAUME | TRUE |
| ENV_2025_04_0144 | IND | sativa | sativa | LANDRACE | South Asia & Middle East | SAMEA | TRUE |
| ENV_2025_04_0146 | ARG | sativa | sativa | CULTIVATED | South America | SAMER | TRUE |
| ENV_2025_04_0147 | ESP | sativa | sativa | CULTIVATED | Southern & Eastern Europe | SEEUR | TRUE |
| ENV_2025_04_0148 | CHL | sativa | sativa | CULTIVATED | South America | SAMER | TRUE |
| ENV_2025_04_0151 | TUN | sativa | sativa | CULTIVATED | South Asia & Middle East | SAMEA | TRUE |
| ENV_2025_04_0154 | AUS | varia | sativa | CULTIVATED | North America | NAMER | TRUE |
| ENV_2025_04_0155 | AUS | sativa | sativa | CULTIVATED | South Asia & Middle East | SAMEA | FALSE |
| ENV_2025_04_0156 | SDN | varia | sativa | WILD | South Asia & Arabian Peninsula | SAARA | TRUE |
| ENV_2025_04_0157 | ZAF | sativa | sativa | CULTIVATED | South Asia & Middle East | SAMEA | TRUE |

| code | country | taxon_passport | taxon_dapc | status | cluster | cluster_short | high_confidence |
|---|---|---|---|---|---|---|---|
| ENV_2025_04_0158 | NA | sativa | sativa | CULTIVATED | South Asia & Middle East | SAMEA | FALSE |
| ENV_2025_04_0159 | CHL | sativa | sativa | LANDRACE | South America | SAMER | TRUE |
| ENV_2025_04_0160 | DZA | sativa | sativa | LANDRACE | South Asia & Middle East | SAMEA | TRUE |
| ENV_2025_04_0161 | GEO | varia | varia | WILD | Caucasus | CAUCA | TRUE |
| ENV_2025_04_0162 | KAZ | falcata | falcata | WILD | Central Asia I | CASIA1 | TRUE |
| ENV_2025_04_0163 | TUR | varia | caerulea | WILD | Caucasus & Anatolia | CAUAN | TRUE |
| ENV_2025_04_0164 | IRN | sativa | sativa | WILD | Irano-Turanian Region | IRTUR | TRUE |
| ENV_2025_04_0165 | KAZ | falcata | falcata | WILD | Central Asia I | CASIA1 | TRUE |
| ENV_2025_04_0166 | KAZ | falcata | falcata | WILD | Northern Eurasia | NEURA | TRUE |
| ENV_2025_04_0167 | RUS | caerulea | caerulea | LANDRACE | Caucasus & Anatolia | CAUAN | TRUE |
| ENV_2025_04_0168 | ROU | falcata | falcata | WILD | Central Asia I | CASIA1 | TRUE |
| ENV_2025_04_0169 | TUR | caerulea | caerulea | WILD | Caucasus & Anatolia | CAUAN | TRUE |
| ENV_2025_04_0171 | GEO | caerulea | caerulea | WILD | Caucasus & Anatolia | CAUAN | TRUE |
| ENV_2025_04_0172 | KAZ | caerulea | varia | WILD | Central Asia II | CASIA2 | TRUE |
| ENV_2025_04_0173 | RUS | caerulea | caerulea | UNCERTAIN | Caucasus & Anatolia | CAUAN | TRUE |
| ENV_2025_04_0175 | KAZ | varia | varia | WILD | Central Asia II | CASIA2 | TRUE |
| ENV_2025_04_0201 | TUR | caerulea | caerulea | WILD | Central Asia | CASIA | TRUE |
| ENV_2025_04_0202 | TUR | sativa | sativa | WILD | Irano-Turanian Region | IRTUR | TRUE |
| ENV_2025_04_0203 | USA | sativa | sativa | CULTIVATED | Central Asia & Near East | CANEA | TRUE |
| ENV_2025_04_0204 | KAZ | falcata | varia | WILD | Central Asia I | CASIA1 | TRUE |
| ENV_2025_04_0205 | GEO | sativa | caerulea | WILD | Caucasus & Anatolia | CAUAN | TRUE |
| ENV_2025_04_0206 | KAZ | falcata | falcata | WILD | Central Asia I | CASIA1 | TRUE |
| ENV_2025_04_0207 | KAZ | varia | varia | WILD | Central Asia II | CASIA2 | TRUE |
| ENV_2025_04_0210 | AZE | sativa | sativa | LANDRACE | Southern & Eastern Europe | SEEUR | TRUE |
| ENV_2025_04_0211 | SAU | sativa | sativa | WILD | South Asia & Arabian Peninsula | SAARA | TRUE |
| ENV_2025_04_0212 | AZE | sativa | sativa | LANDRACE | Southern & Eastern Europe | SEEUR | TRUE |
| ENV_2025_04_0214 | DNK | sativa | sativa | CULTIVATED | Western & Central Europe | WCEUR | TRUE |
| ENV_2025_04_0215 | KAZ | varia | varia | WILD | Central Asia I | CASIA1 | TRUE |
| ENV_2025_04_0216 | PER | sativa | sativa | CULTIVATED | South America | SAMER | TRUE |
| ENV_2025_04_0217 | AZE | caerulea | sativa | WILD | Irano-Turanian Region | IRTUR | TRUE |
| ENV_2025_04_0220 | AZE | sativa | sativa | LANDRACE | Southern & Eastern Europe | SEEUR | TRUE |
| ENV_2025_04_0225 | SRB | sativa | sativa | CULTIVATED | Southern & Eastern Europe | SEEUR | TRUE |
| ENV_2025_04_0227 | GRC | sativa | sativa | WILD | Caucasus & Mediterranean Basin | CAUME | TRUE |
| ENV_2025_04_0230 | GEO | falcata | varia | WILD | Caucasus | CAUCA | TRUE |
| ENV_2025_04_0231 | URY | sativa | sativa | CULTIVATED | Southern & Eastern Europe | SEEUR | TRUE |

| code | country | taxon_passport | taxon_dapc | status | cluster | cluster_short | high_confidence |
|---|---|---|---|---|---|---|---|
| ENV_2025_04_0234 | EGY | sativa | sativa | WILD | South Asia & Arabian Peninsula | SAARA | TRUE |
| ENV_2025_04_0235 | RUS | sativa | sativa | WILD | Irano-Turanian Region | IRTUR | TRUE |
| ENV_2025_04_0236 | CHN | varia | sativa | CULTIVATED | Scandinavia | SCAND | TRUE |
| ENV_2025_04_0237 | GRC | varia | sativa | WILD | Caucasus & Mediterranean Basin | CAUME | FALSE |
| ENV_2025_04_0238 | ESP | sativa | sativa | WILD | Caucasus & Mediterranean Basin | CAUME | TRUE |
| ENV_2025_04_0239 | SAU | sativa | sativa | WILD | South Asia & Arabian Peninsula | SAARA | FALSE |
| ENV_2025_04_0240 | URY | sativa | sativa | CULTIVATED | Southern & Eastern Europe | SEEUR | TRUE |
| ENV_2025_04_0241 | TUN | sativa | sativa | CULTIVATED | South Asia & Middle East | SAMEA | TRUE |
| ENV_2025_04_0242 | AZE | sativa | sativa | LANDRACE | Southern & Eastern Europe | SEEUR | TRUE |
| ENV_2025_04_0243 | AUS | sativa | sativa | CULTIVATED | South Asia & Middle East | SAMEA | TRUE |
| ENV_2025_04_0244 | TUN | sativa | sativa | CULTIVATED | South Asia & Middle East | SAMEA | TRUE |
| ENV_2025_04_0246 | MAR | sativa | sativa | LANDRACE | Scandinavia | SCAND | TRUE |
| ENV_2025_04_0247 | TUR | sativa | sativa | WILD | Caucasus & Mediterranean Basin | CAUME | TRUE |
| ENV_2025_04_0248 | AUS | sativa | sativa | CULTIVATED | Southern & Eastern Europe | SEEUR | FALSE |
| ENV_2025_04_0249 | RUS | sativa | sativa | WILD | Irano-Turanian Region | IRTUR | TRUE |
| ENV_2025_04_0250 | ITA | sativa | sativa | CULTIVATED | Southern & Eastern Europe | SEEUR | TRUE |
| ENV_2025_04_0251 | KAZ | falcata | falcata | WILD | Central Asia I | CASIA1 | TRUE |
| ENV_2025_04_0252 | KAZ | falcata | falcata | WILD | Central Asia I | CASIA1 | TRUE |
| ENV_2025_04_0253 | KAZ | varia | varia | WILD | Central Asia I | CASIA1 | TRUE |
| ENV_2025_04_0254 | KAZ | caerulea | varia | WILD | Central Asia II | CASIA2 | TRUE |
| ENV_2025_04_0257 | KAZ | varia | varia | WILD | Central Asia I | CASIA1 | TRUE |
| ENV_2025_04_0260 | AZE | caerulea | caerulea | WILD | Caucasus & Anatolia | CAUAN | TRUE |
| ENV_2025_04_0261 | KAZ | varia | varia | WILD | Central Asia II | CASIA2 | TRUE |
| ENV_2025_04_0262 | AZE | caerulea | caerulea | WILD | Caucasus & Anatolia | CAUAN | TRUE |
| ENV_2025_04_0266 | ARG | sativa | sativa | CULTIVATED | South America | SAMER | TRUE |
| ENV_2025_04_0271 | AZE | caerulea | caerulea | WILD | Caucasus & Anatolia | CAUAN | TRUE |
| ENV_2025_04_0292 | IRN | sativa | caerulea | WILD | Caucasus & Anatolia | CAUAN | TRUE |
| ENV_2025_04_0295 | AZE | caerulea | caerulea | WILD | Caucasus & Anatolia | CAUAN | TRUE |
| ENV_2025_04_0296 | KAZ | falcata | falcata | WILD | Central Asia I | CASIA1 | TRUE |
| ENV_2025_04_0297 | IRN | sativa | sativa | WILD | Caucasus & Mediterranean Basin | CAUME | FALSE |
| ENV_2025_04_0298 | RUS | falcata | falcata | WILD | Central Asia II | CASIA2 | TRUE |
| ENV_2025_04_0300 | CHN | falcata | falcata | WILD | Central Asia I | CASIA1 | TRUE |
| ENV_2025_04_0302 | KAZ | falcata | falcata | WILD | Central Asia II | CASIA2 | FALSE |
| ENV_2025_04_0304 | KAZ | falcata | sativa | WILD | Caucasus & Mediterranean Basin | CAUME | TRUE |
| ENV_2025_04_0305 | CHN | varia | sativa | CULTIVATED | South Asia & Middle East | SAMEA | TRUE |

| code | country | taxon_passport | taxon_dapc | status | cluster | cluster_short | high_confidence |
| --- | --- | --- | --- | --- | --- | --- | --- |
| ENV_2025_04_0307 | MAR | sativa | sativa | LANDRACE | South Asia & Middle East | SAMEA | TRUE |
| ENV_2025_04_0310 | CHN | sativa | sativa | CULTIVATED | East Asia | EASIA | TRUE |
| ENV_2025_04_0312 | PAK | sativa | sativa | WILD | South Asia & Arabian Peninsula | SAARA | TRUE |
| ENV_2025_04_0330 | KAZ | falcata | falcata | WILD | Central Asia I | CASIA1 | FALSE |
| ENV_2025_04_0332 | UZB | caerulea | caerulea | UNCERTAIN | Central Asia | CASIA | TRUE |
| ENV_2025_04_0337 | CHN | sativa | sativa | CULTIVATED | East Asia | EASIA | TRUE |
| ENV_2025_04_0338 | AZE | sativa | sativa | WILD | Caucasus & Mediterranean Basin | CAUME | TRUE |
| ENV_2025_04_0340 | CHN | sativa | sativa | CULTIVATED | Western & Central Europe | WCEUR | TRUE |
| ENV_2025_04_0343 | MAR | sativa | sativa | CULTIVATED | Southern & Eastern Europe | SEEUR | TRUE |
| ENV_2025_04_0344 | ROU | sativa | sativa | CULTIVATED | Southern & Eastern Europe | SEEUR | TRUE |
| ENV_2025_04_0345 | CHN | sativa | sativa | CULTIVATED | East Asia | EASIA | TRUE |
| ENV_2025_04_0346 | TUN | sativa | sativa | WILD | Caucasus & Mediterranean Basin | CAUME | TRUE |
| ENV_2025_04_0348 | AZE | caerulea | sativa | WILD | South Asia & Arabian Peninsula | SAARA | FALSE |
| ENV_2025_04_0349 | CHN | varia | sativa | CULTIVATED | East Asia | EASIA | TRUE |
| ENV_2025_04_0350 | TUR | caerulea | caerulea | WILD | Caucasus & Anatolia | CAUAN | TRUE |
| ENV_2025_04_0353 | NA | sativa | sativa | CULTIVATED | South Asia & Middle East | SAMEA | TRUE |
| ENV_2025_04_0356 | ITA | sativa | sativa | LANDRACE | Southern & Eastern Europe | SEEUR | TRUE |
| ENV_2025_04_0357 | BRA | sativa | sativa | CULTIVATED | Southern & Eastern Europe | SEEUR | TRUE |
| ENV_2025_04_0360 | AUS | sativa | sativa | CULTIVATED | South Asia & Middle East | SAMEA | TRUE |
| ENV_2025_04_0362 | KAZ | falcata | falcata | WILD | Central Asia II | CASIA2 | TRUE |
| ENV_2025_04_0363 | AFG | sativa | sativa | WILD | Irano-Turanian Region | IRTUR | TRUE |
| ENV_2025_04_0364 | UZB | NA | caerulea | UNCERTAIN | Central Asia | CASIA | TRUE |
| ENV_2025_04_0365 | USA | sativa | sativa | CULTIVATED | Southern & Eastern Europe | SEEUR | TRUE |
| ENV_2025_04_0366 | SAU | sativa | sativa | CULTIVATED | South Asia & Middle East | SAMEA | TRUE |
| ENV_2025_04_0368 | ESP | varia | sativa | WILD | Caucasus & Mediterranean Basin | CAUME | TRUE |
| ENV_2025_04_0370 | SAU | sativa | sativa | CULTIVATED | South Asia & Middle East | SAMEA | TRUE |
| ENV_2025_04_0371 | CHN | sativa | sativa | CULTIVATED | East Asia | EASIA | TRUE |
| ENV_2025_04_0372 | AUS | sativa | sativa | CULTIVATED | South Asia & Middle East | SAMEA | TRUE |
| ENV_2025_04_0373 | ARG | sativa | sativa | CULTIVATED | South America | SAMER | TRUE |
| ENV_2025_04_0374 | PER | sativa | sativa | CULTIVATED | South America | SAMER | TRUE |
| ENV_2025_04_0375 | MAR | sativa | sativa | LANDRACE | South Asia & Middle East | SAMEA | TRUE |
| ENV_2025_04_0376 | URY | sativa | sativa | CULTIVATED | South Asia & Middle East | SAMEA | TRUE |
| ENV_2025_04_0377 | AZE | caerulea | caerulea | WILD | Caucasus & Anatolia | CAUAN | TRUE |
| ENV_2025_04_0378 | KAZ | caerulea | caerulea | WILD | Central Asia | CASIA | TRUE |
| ENV_2025_04_0379 | TUR | caerulea | caerulea | WILD | Caucasus & Anatolia | CAUAN | TRUE |

| code | country | taxon_passport | taxon_dapc | status | cluster | cluster_short | high_confidence |
|---|---|---|---|---|---|---|---|
| ENV_2025_04_0380 | KAZ | falcata | falcata | WILD | Central Asia I | CASIA1 | FALSE |
| ENV_2025_04_0381 | KAZ | varia | falcata | WILD | Central Asia I | CASIA1 | TRUE |
| ENV_2025_04_0382 | IRN | caerulea | caerulea | UNCERTAIN | Caucasus & Anatolia | CAUAN | TRUE |
| ENV_2025_04_0387 | AZE | caerulea | caerulea | WILD | Caucasus & Anatolia | CAUAN | TRUE |
| ENV_2025_04_0388 | KAZ | falcata | falcata | WILD | Central Asia I | CASIA1 | TRUE |
| ENV_2025_04_0390 | KAZ | falcata | falcata | WILD | Central Asia I | CASIA1 | TRUE |
| ENV_2025_04_0394 | AZE | caerulea | caerulea | WILD | Caucasus & Anatolia | CAUAN | TRUE |
| ENV_2025_04_0403 | SAU | sativa | sativa | CULTIVATED | South Asia & Middle East | SAMEA | TRUE |
| ENV_2025_04_0404 | IRN | sativa | sativa | WILD | Caucasus & Mediterranean Basin | CAUME | FALSE |
| ENV_2025_04_0405 | TUR | varia | sativa | WILD | Caucasus & Mediterranean Basin | CAUME | TRUE |
| ENV_2025_04_0407 | ARG | sativa | sativa | CULTIVATED | South America | SAMER | TRUE |
| ENV_2025_04_0408 | CHL | sativa | sativa | LANDRACE | South America | SAMER | TRUE |
| ENV_2025_04_0409 | IRN | sativa | sativa | WILD | Irano-Turanian Region | IRTUR | TRUE |
| ENV_2025_04_0410 | IRN | caerulea | sativa | WILD | Caucasus & Mediterranean Basin | CAUME | TRUE |
| ENV_2025_04_0411 | KAZ | varia | varia | WILD | Central Asia I | CASIA1 | TRUE |
| ENV_2025_04_0412 | RUS | varia | falcata | WILD | Central Asia II | CASIA2 | TRUE |
| ENV_2025_04_0413 | AZE | caerulea | caerulea | WILD | Caucasus & Anatolia | CAUAN | TRUE |
| ENV_2025_04_0414 | KAZ | caerulea | caerulea | WILD | Central Asia | CASIA | TRUE |
| ENV_2025_04_0415 | AZE | varia | sativa | LANDRACE | Southern & Eastern Europe | SEEUR | TRUE |
| ENV_2025_04_0416 | KAZ | varia | varia | WILD | Central Asia I | CASIA1 | TRUE |
| ENV_2025_04_0433 | KAZ | falcata | falcata | WILD | Central Asia II | CASIA2 | TRUE |
| ENV_2025_04_0437 | KAZ | falcata | varia | WILD | Central Asia I | CASIA1 | TRUE |
| ENV_2025_04_0451 | UZB | sativa | sativa | CULTIVATED | Central Asia & Near East | CANEA | TRUE |
| ENV_2025_04_0453 | TUR | sativa | sativa | WILD | Caucasus & Mediterranean Basin | CAUME | FALSE |
| ENV_2025_04_0454 | IRN | sativa | sativa | WILD | South Asia & Arabian Peninsula | SAARA | TRUE |
| ENV_2025_04_0456 | KAZ | falcata | falcata | WILD | Central Asia I | CASIA1 | FALSE |
| ENV_2025_04_0459 | KAZ | varia | varia | WILD | Central Asia I | CASIA1 | TRUE |
| ENV_2025_04_0460 | CHL | sativa | sativa | LANDRACE | South America | SAMER | TRUE |
| ENV_2025_04_0463 | KAZ | sativa | sativa | WILD | Irano-Turanian Region | IRTUR | TRUE |
| ENV_2025_04_0465 | RUS | sativa | sativa | CULTIVATED | Southern & Eastern Europe | SEEUR | TRUE |
| ENV_2025_04_0466 | NA | sativa | sativa | CULTIVATED | South Asia & Middle East | SAMEA | TRUE |
| ENV_2025_04_0467 | MAR | sativa | sativa | LANDRACE | South Asia & Middle East | SAMEA | TRUE |
| ENV_2025_04_0468 | ARG | sativa | sativa | CULTIVATED | South America | SAMER | TRUE |
| ENV_2025_04_0472 | KAZ | sativa | sativa | LANDRACE | Central Asia & Near East | CANEA | TRUE |
| ENV_2025_04_0473 | KAZ | sativa | sativa | WILD | Irano-Turanian Region | IRTUR | TRUE |

| code | country | taxon_passport | taxon_dapc | status | cluster | cluster_short | high_confidence |
| --- | --- | --- | --- | --- | --- | --- | --- |
| ENV_2025_04_0475 | EGY | sativa | sativa | WILD | South Asia & Arabian Peninsula | SAARA | TRUE |
| ENV_2025_04_0477 | AFG | sativa | sativa | LANDRACE | Central Asia & Near East | CANEA | TRUE |
| ENV_2025_04_0480 | MEX | sativa | sativa | LANDRACE | South America | SAMER | TRUE |
| ENV_2025_04_0488 | KAZ | varia | sativa | WILD | Irano-Turanian Region | IRTUR | TRUE |
| ENV_2025_04_0513 | AFG | sativa | sativa | LANDRACE | Central Asia & Near East | CANEA | TRUE |
| ENV_2025_04_0517 | KAZ | caerulea | caerulea | WILD | Central Asia | CASIA | TRUE |
| ENV_2025_04_0520 | KAZ | falcata | falcata | WILD | Central Asia I | CASIA1 | FALSE |
| ENV_2025_04_0523 | IRN | caerulea | sativa | WILD | Irano-Turanian Region | IRTUR | TRUE |
| ENV_2025_04_0524 | RUS | sativa | sativa | CULTIVATED | Southern & Eastern Europe | SEEUR | TRUE |
| ENV_2025_04_0525 | KAZ | caerulea | sativa | WILD | Irano-Turanian Region | IRTUR | TRUE |
| ENV_2025_04_0526 | IRN | sativa | caerulea | WILD | Caucasus & Anatolia | CAUAN | TRUE |
| ENV_2025_04_0527 | RUS | caerulea | caerulea | LANDRACE | Caucasus & Anatolia | CAUAN | TRUE |
| ENV_2025_04_0528 | GEO | varia | varia | WILD | Caucasus | CAUCA | TRUE |
| ENV_2025_04_0529 | GEO | varia | varia | WILD | Caucasus | CAUCA | TRUE |
| ENV_2025_04_0530 | KAZ | varia | falcata | WILD | Central Asia II | CASIA2 | TRUE |
| ENV_2025_04_0531 | KAZ | caerulea | caerulea | WILD | Central Asia | CASIA | TRUE |
| ENV_2025_04_0533 | IRN | sativa | caerulea | WILD | Caucasus & Anatolia | CAUAN | TRUE |
| ENV_2025_04_0534 | SAU | sativa | sativa | WILD | South Asia & Arabian Peninsula | SAARA | TRUE |
| ENV_2025_04_0535 | GEO | varia | varia | WILD | Caucasus | CAUCA | TRUE |
| ENV_2025_04_0536 | RUS | varia | falcata | WILD | Central Asia II | CASIA2 | TRUE |
| ENV_2025_04_0537 | ESP | sativa | sativa | CULTIVATED | Central Asia & Near East | CANEA | TRUE |
| ENV_2025_04_0538 | AZE | caerulea | sativa | WILD | Caucasus & Mediterranean Basin | CAUME | TRUE |
| ENV_2025_04_0540 | USA | sativa | sativa | CULTIVATED | Southern & Eastern Europe | SEEUR | TRUE |
| ENV_2025_04_0541 | TUN | sativa | sativa | CULTIVATED | South Asia & Middle East | SAMEA | TRUE |
| ENV_2025_04_0542 | UZB | sativa | sativa | CULTIVATED | South Asia & Middle East | SAMEA | FALSE |
| ENV_2025_04_0543 | KAZ | sativa | sativa | CULTIVATED | Central Asia & Near East | CANEA | TRUE |
| ENV_2025_04_0544 | ARG | sativa | sativa | CULTIVATED | South America | SAMER | TRUE |
| ENV_2025_04_0545 | EGY | sativa | sativa | WILD | South Asia & Arabian Peninsula | SAARA | TRUE |
| ENV_2025_04_0549 | CHN | sativa | sativa | CULTIVATED | East Asia | EASIA | TRUE |
| ENV_2025_04_0550 | CHL | sativa | sativa | LANDRACE | South America | SAMER | TRUE |
| ENV_2025_04_0552 | PER | sativa | sativa | CULTIVATED | South America | SAMER | TRUE |
| ENV_2025_04_0553 | PER | sativa | sativa | CULTIVATED | South America | SAMER | TRUE |
| ENV_2025_04_0554 | AZE | sativa | sativa | LANDRACE | Southern & Eastern Europe | SEEUR | TRUE |
| ENV_2025_04_0556 | SAU | sativa | sativa | CULTIVATED | South Asia & Middle East | SAMEA | TRUE |
| ENV_2025_04_0557 | PER | sativa | sativa | LANDRACE | South America | SAMER | TRUE |

| code | country | taxon_passport | taxon_dapc | status | cluster | cluster_short | high_confidence |
| --- | --- | --- | --- | --- | --- | --- | --- |
| ENV_2025_04_0558 | RUS | falcata | falcata | WILD | Northern Eurasia | NEURA | TRUE |
| ENV_2025_04_0559 | CHN | sativa | sativa | CULTIVATED | East Asia | EASIA | TRUE |
| ENV_2025_04_0564 | KAZ | varia | varia | WILD | Central Asia II | CASIA2 | TRUE |
| ENV_2025_04_0567 | NA | varia | falcata | WILD | Central Asia II | CASIA2 | TRUE |
| ENV_2025_04_0568 | CHN | varia | sativa | CULTIVATED | East Asia | EASIA | TRUE |
| ENV_2025_04_0569 | MNG | varia | falcata | WILD | Central Asia II | CASIA2 | TRUE |
| ENV_2025_04_0570 | AUS | sativa | sativa | CULTIVATED | South Asia & Middle East | SAMEA | TRUE |
| ENV_2025_04_0575 | NA | NA | falcata | UNCERTAIN | Central Asia II | CASIA2 | TRUE |
| ENV_2025_04_0577 | GRC | sativa | sativa | CULTIVATED | Southern & Eastern Europe | SEEUR | TRUE |
| ENV_2025_04_0579 | IND | sativa | sativa | WILD | South Asia & Arabian Peninsula | SAARA | TRUE |
| ENV_2025_04_0580 | IND | sativa | sativa | WILD | South Asia & Arabian Peninsula | SAARA | TRUE |
| ENV_2025_04_0581 | CHN | sativa | sativa | CULTIVATED | East Asia | EASIA | TRUE |
| ENV_2025_04_0590 | AUS | sativa | sativa | CULTIVATED | South Asia & Middle East | SAMEA | FALSE |
| ENV_2025_04_0591 | AUS | sativa | sativa | CULTIVATED | South Asia & Middle East | SAMEA | FALSE |
| ENV_2025_04_0592 | AUS | varia | sativa | CULTIVATED | South America | SAMER | FALSE |
| ENV_2025_04_0593 | AZE | caerulea | caerulea | WILD | Caucasus & Anatolia | CAUAN | TRUE |
| ENV_2025_04_0594 | AZE | sativa | caerulea | CULTIVATED | Caucasus & Anatolia | CAUAN | TRUE |
| ENV_2025_04_0596 | AZE | caerulea | caerulea | WILD | Caucasus & Anatolia | CAUAN | TRUE |
| ENV_2025_04_0597 | RUS | varia | caerulea | WILD | Caucasus & Anatolia | CAUAN | TRUE |
| ENV_2025_04_0598 | KAZ | varia | varia | WILD | Central Asia II | CASIA2 | TRUE |
| ENV_2025_04_0599 | KAZ | falcata | falcata | WILD | Central Asia I | CASIA1 | TRUE |
| ENV_2025_04_0600 | RUS | caerulea | caerulea | WILD | Caucasus & Anatolia | CAUAN | TRUE |
| ENV_2025_04_0601 | AZE | varia | falcata | WILD | Europe | EUROP | TRUE |
| ENV_2025_04_0602 | LBN | varia | sativa | WILD | Caucasus & Mediterranean Basin | CAUME | TRUE |
| ENV_2025_04_0603 | SAU | sativa | sativa | CULTIVATED | South Asia & Middle East | SAMEA | TRUE |
| ENV_2025_04_0604 | TUR | varia | sativa | WILD | Caucasus & Mediterranean Basin | CAUME | TRUE |
| ENV_2025_04_0606 | AZE | sativa | sativa | WILD | Caucasus & Mediterranean Basin | CAUME | TRUE |
| ENV_2025_04_0608 | AZE | sativa | sativa | WILD | Caucasus & Mediterranean Basin | CAUME | TRUE |
| ENV_2025_04_0609 | KGZ | sativa | sativa | WILD | Irano-Turanian Region | IRTUR | TRUE |
| ENV_2025_04_0610 | TUN | sativa | sativa | CULTIVATED | South Asia & Middle East | SAMEA | TRUE |
| ENV_2025_04_0612 | PAK | sativa | sativa | WILD | South Asia & Arabian Peninsula | SAARA | TRUE |
| ENV_2025_04_0613 | AFG | sativa | sativa | WILD | Irano-Turanian Region | IRTUR | TRUE |
| ENV_2025_04_0614 | AZE | sativa | sativa | LANDRACE | Central Asia & Near East | CANEA | TRUE |
| ENV_2025_04_0615 | JPN | sativa | sativa | CULTIVATED | South Asia & Middle East | SAMEA | TRUE |
| ENV_2025_04_0616 | BGR | sativa | sativa | CULTIVATED | Southern & Eastern Europe | SEEUR | TRUE |

| code | country | taxon_passport | taxon_dapc | status | cluster | cluster_short | high_confidence |
| --- | --- | --- | --- | --- | --- | --- | --- |
| ENV_2025_04_0619 | KAZ | sativa | sativa | CULTIVATED | Central Asia & Near East | CANEA | TRUE |
| ENV_2025_04_0642 | TUR | caerulea | caerulea | WILD | Caucasus & Anatolia | CAUAN | TRUE |
| ENV_2025_04_0644 | KAZ | varia | sativa | WILD | Caucasus & Mediterranean Basin | CAUME | TRUE |
| ENV_2025_04_0651 | IRN | caerulea | caerulea | WILD | Central Asia | CASIA | TRUE |
| ENV_2025_04_0657 | KAZ | falcata | falcata | WILD | Central Asia I | CASIA1 | FALSE |
| ENV_2025_04_0659 | USA | sativa | sativa | CULTIVATED | Southern & Eastern Europe | SEEUR | FALSE |
| ENV_2025_04_0660 | IRN | sativa | sativa | WILD | Irano-Turanian Region | IRTUR | FALSE |
| ENV_2025_04_0663 | ARG | sativa | sativa | CULTIVATED | South America | SAMER | FALSE |
| ENV_2025_04_0665 | CHN | varia | sativa | CULTIVATED | Central Asia & Near East | CANEA | FALSE |
| ENV_2025_04_0666 | TUR | sativa | sativa | WILD | Irano-Turanian Region | IRTUR | FALSE |
| ENV_2025_04_0668 | PER | sativa | sativa | CULTIVATED | South America | SAMER | TRUE |
| ENV_2025_04_0669 | PER | sativa | sativa | CULTIVATED | South America | SAMER | TRUE |
| ENV_2025_04_0672 | KAZ | sativa | sativa | CULTIVATED | Central Asia & Near East | CANEA | TRUE |
| ENV_2025_04_0678 | GEO | varia | sativa | WILD | Caucasus & Mediterranean Basin | CAUME | TRUE |
| ENV_2025_04_0679 | PAK | sativa | sativa | WILD | Irano-Turanian Region | IRTUR | TRUE |
| ENV_2025_04_0680 | AUS | varia | sativa | CULTIVATED | Central Asia & Near East | CANEA | FALSE |
| ENV_2025_04_0688 | AFG | sativa | sativa | LANDRACE | Central Asia & Near East | CANEA | TRUE |
| ENV_2025_04_0697 | AZE | caerulea | caerulea | WILD | Caucasus & Anatolia | CAUAN | TRUE |
| ENV_2025_04_0698 | KAZ | falcata | falcata | WILD | Central Asia I | CASIA1 | TRUE |
| ENV_2025_04_0699 | AZE | caerulea | caerulea | WILD | Caucasus & Anatolia | CAUAN | TRUE |
| ENV_2025_04_0702 | KAZ | falcata | falcata | WILD | Central Asia II | CASIA2 | FALSE |
| ENV_2025_04_0703 | AZE | caerulea | caerulea | WILD | Caucasus & Anatolia | CAUAN | TRUE |
| ENV_2025_04_0704 | KAZ | falcata | falcata | WILD | Northern Eurasia | NEURA | TRUE |
| ENV_2025_04_0705 | MNG | falcata | falcata | WILD | Central Asia I | CASIA1 | TRUE |
| ENV_2025_04_0706 | MNG | falcata | falcata | WILD | Central Asia I | CASIA1 | FALSE |
| ENV_2025_04_0707 | MNG | falcata | falcata | WILD | Central Asia I | CASIA1 | TRUE |
| ENV_2025_04_0708 | RUS | falcata | falcata | WILD | Northern Eurasia | NEURA | TRUE |
| ENV_2025_04_0709 | SAU | sativa | sativa | WILD | South Asia & Arabian Peninsula | SAARA | TRUE |
| ENV_2025_04_0710 | RUS | sativa | sativa | WILD | Irano-Turanian Region | IRTUR | FALSE |
| ENV_2025_04_0711 | IRN | sativa | caerulea | WILD | Caucasus & Anatolia | CAUAN | TRUE |
| ENV_2025_04_0713 | RUS | sativa | sativa | WILD | Caucasus & Mediterranean Basin | CAUME | TRUE |
| ENV_2025_04_0715 | RUS | sativa | sativa | CULTIVATED | Southern & Eastern Europe | SEEUR | FALSE |
| ENV_2025_04_0716 | UZB | sativa | sativa | CULTIVATED | Central Asia & Near East | CANEA | TRUE |
| ENV_2025_04_0717 | IND | sativa | sativa | CULTIVATED | South Asia & Middle East | SAMEA | TRUE |
| ENV_2025_04_0718 | RUS | varia | falcata | WILD | Central Asia II | CASIA2 | TRUE |

| code | country | taxon_passport | taxon_dapc | status | cluster | cluster_short | high_confidence |
| --- | --- | --- | --- | --- | --- | --- | --- |
| ENV_2025_04_0719 | RUS | falcata | falcata | WILD | Northern Eurasia | NEURA | TRUE |
| ENV_2025_04_0721 | KEN | sativa | sativa | CULTIVATED | South America | SAMER | TRUE |
| ENV_2025_04_0723 | IRN | sativa | sativa | WILD | Caucasus & Mediterranean Basin | CAUME | TRUE |
| ENV_2025_04_0725 | YEM | sativa | sativa | WILD | Caucasus & Mediterranean Basin | CAUME | FALSE |
| ENV_2025_04_0728 | SRB | sativa | sativa | CULTIVATED | Southern & Eastern Europe | SEEUR | TRUE |
| ENV_2025_04_0746 | ROU | varia | falcata | WILD | Europe | EUROP | TRUE |
| ENV_2025_04_0749 | ESP | sativa | sativa | CULTIVATED | Southern & Eastern Europe | SEEUR | TRUE |
| ENV_2025_04_0753 | SAU | sativa | sativa | WILD | South Asia & Arabian Peninsula | SAARA | TRUE |
| ENV_2025_04_0755 | ESP | sativa | sativa | CULTIVATED | Southern & Eastern Europe | SEEUR | FALSE |
| ENV_2025_04_0756 | SWE | sativa | sativa | CULTIVATED | Western & Central Europe | WCEUR | TRUE |
| ENV_2025_04_0758 | DZA | sativa | sativa | LANDRACE | South Asia & Middle East | SAMEA | TRUE |
| ENV_2025_04_0760 | RUS | sativa | sativa | WILD | Caucasus & Mediterranean Basin | CAUME | TRUE |
| ENV_2025_04_0761 | CHN | sativa | sativa | CULTIVATED | East Asia | EASIA | TRUE |
| ENV_2025_04_0763 | KAZ | sativa | sativa | WILD | Irano-Turanian Region | IRTUR | TRUE |
| ENV_2025_04_0764 | CHN | varia | sativa | CULTIVATED | South Asia & Middle East | SAMEA | TRUE |
| ENV_2025_04_0765 | ARG | sativa | sativa | CULTIVATED | South America | SAMER | TRUE |
| ENV_2025_04_0766 | SDN | sativa | sativa | WILD | South Asia & Arabian Peninsula | SAARA | TRUE |
| ENV_2025_04_0767 | CZE | sativa | sativa | CULTIVATED | Southern & Eastern Europe | SEEUR | FALSE |
| ENV_2025_04_0768 | IND | sativa | sativa | WILD | Caucasus & Mediterranean Basin | CAUME | TRUE |
| ENV_2025_04_0769 | IRN | sativa | caerulea | WILD | Caucasus & Anatolia | CAUAN | TRUE |
| ENV_2025_04_0770 | KAZ | varia | varia | WILD | Central Asia I | CASIA1 | TRUE |
| ENV_2025_04_0771 | KAZ | caerulea | caerulea | WILD | Caucasus & Anatolia | CAUAN | TRUE |
| ENV_2025_04_0773 | ITA | falcata | falcata | WILD | Europe | EUROP | TRUE |
| ENV_2025_04_0774 | NPL | falcata | falcata | WILD | Central Asia II | CASIA2 | TRUE |
| ENV_2025_04_0775 | NPL | falcata | falcata | WILD | Central Asia II | CASIA2 | TRUE |
| ENV_2025_04_0776 | NPL | falcata | falcata | WILD | Central Asia II | CASIA2 | TRUE |
| ENV_2025_04_0777 | AZE | caerulea | caerulea | WILD | Caucasus & Anatolia | CAUAN | TRUE |
| ENV_2025_04_0778 | KAZ | varia | caerulea | WILD | Caucasus & Anatolia | CAUAN | TRUE |
| ENV_2025_04_0780 | KAZ | caerulea | varia | WILD | Central Asia II | CASIA2 | TRUE |
| ENV_2025_04_0781 | GEO | varia | varia | WILD | Caucasus | CAUCA | TRUE |
| ENV_2025_04_0782 | KAZ | varia | falcata | WILD | Central Asia I | CASIA1 | TRUE |
| ENV_2025_04_0783 | KAZ | caerulea | varia | WILD | Central Asia II | CASIA2 | TRUE |
| ENV_2025_04_0785 | TUR | caerulea | caerulea | UNCERTAIN | Caucasus & Anatolia | CAUAN | TRUE |
| ENV_2025_04_0786 | AZE | caerulea | caerulea | WILD | Caucasus & Anatolia | CAUAN | TRUE |
| ENV_2025_04_0787 | AZE | caerulea | caerulea | WILD | Caucasus & Anatolia | CAUAN | TRUE |

| code | country | taxon_passport | taxon_dapc | status | cluster | cluster_short | high_confidence |
|---|---|---|---|---|---|---|---|
| ENV_2025_04_0788 | KAZ | varia | varia | WILD | Central Asia I | CASIA1 | TRUE |
| ENV_2025_04_0789 | AZE | caerulea | caerulea | WILD | Caucasus & Anatolia | CAUAN | TRUE |
| ENV_2025_04_0791 | GEO | caerulea | caerulea | LANDRACE | Caucasus & Anatolia | CAUAN | TRUE |
| ENV_2025_04_0800 | CHN | varia | falcata | WILD | Central Asia II | CASIA2 | TRUE |
| ENV_2025_04_0801 | GRC | sativa | sativa | WILD | Caucasus & Mediterranean Basin | CAUME | TRUE |
| ENV_2025_04_0802 | SAU | sativa | sativa | CULTIVATED | South Asia & Middle East | SAMEA | TRUE |
| ENV_2025_04_0804 | ESP | varia | sativa | WILD | Caucasus & Mediterranean Basin | CAUME | TRUE |
| ENV_2025_04_0806 | KAZ | varia | falcata | WILD | Central Asia II | CASIA2 | TRUE |
| ENV_2025_04_0807 | KAZ | sativa | sativa | LANDRACE | Central Asia & Near East | CANEA | TRUE |
| ENV_2025_04_0828 | KAZ | varia | falcata | WILD | Central Asia II | CASIA2 | TRUE |
| ENV_2025_04_0832 | SAU | sativa | sativa | WILD | Caucasus & Mediterranean Basin | CAUME | TRUE |
| ENV_2025_04_0833 | CAN | sativa | sativa | CULTIVATED | Southern & Eastern Europe | SEEUR | TRUE |
| ENV_2025_04_0834 | RUS | sativa | sativa | WILD | Irano-Turanian Region | IRTUR | FALSE |
| ENV_2025_04_0836 | IRN | sativa | sativa | WILD | Irano-Turanian Region | IRTUR | TRUE |
| ENV_2025_04_0838 | KAZ | sativa | caerulea | WILD | Central Asia | CASIA | TRUE |
| ENV_2025_04_0839 | AUS | sativa | sativa | CULTIVATED | South Asia & Middle East | SAMEA | TRUE |
| ENV_2025_04_0841 | IRN | sativa | sativa | CULTIVATED | Central Asia & Near East | CANEA | TRUE |
| ENV_2025_04_0842 | IND | sativa | sativa | CULTIVATED | South Asia & Middle East | SAMEA | TRUE |
| ENV_2025_04_0844 | ITA | sativa | sativa | CULTIVATED | Southern & Eastern Europe | SEEUR | TRUE |
| ENV_2025_04_0845 | ARG | sativa | sativa | CULTIVATED | South America | SAMER | TRUE |
| ENV_2025_04_0846 | TUR | sativa | sativa | WILD | Irano-Turanian Region | IRTUR | TRUE |
| ENV_2025_04_0847 | SAU | sativa | sativa | CULTIVATED | South Asia & Middle East | SAMEA | TRUE |
| ENV_2025_04_0848 | CHN | sativa | sativa | CULTIVATED | East Asia | EASIA | TRUE |
| ENV_2025_04_0849 | CHN | sativa | sativa | CULTIVATED | East Asia | EASIA | TRUE |
| ENV_2025_04_0850 | RUS | sativa | sativa | CULTIVATED | Southern & Eastern Europe | SEEUR | TRUE |
| ENV_2025_04_0851 | ARG | sativa | sativa | CULTIVATED | South America | SAMER | TRUE |
| ENV_2025_04_0852 | RUS | sativa | sativa | WILD | Caucasus & Mediterranean Basin | CAUME | TRUE |
| ENV_2025_04_0853 | ARG | sativa | sativa | CULTIVATED | South America | SAMER | TRUE |
| ENV_2025_04_0854 | SYR | sativa | sativa | WILD | Irano-Turanian Region | IRTUR | TRUE |
| ENV_2025_04_0855 | EGY | sativa | sativa | CULTIVATED | Southern & Eastern Europe | SEEUR | TRUE |
| ENV_2025_04_0859 | AUS | varia | sativa | CULTIVATED | South Asia & Middle East | SAMEA | TRUE |
| ENV_2025_04_0860 | IRN | varia | sativa | WILD | Caucasus & Mediterranean Basin | CAUME | TRUE |
| ENV_2025_04_0861 | ITA | sativa | sativa | CULTIVATED | Southern & Eastern Europe | SEEUR | TRUE |
| ENV_2025_04_0862 | CHN | sativa | sativa | LANDRACE | East Asia | EASIA | TRUE |
| ENV_2025_04_0864 | AUS | varia | sativa | CULTIVATED | East Asia | EASIA | TRUE |

| code | country | taxon_passport | taxon_dapc | status | cluster | cluster_short | high_confidence |
|---|---|---|---|---|---|---|---|
| ENV_2025_06_0003 | JPN | sativa | sativa | CULTIVATED | Scandinavia | SCAND | TRUE |
| ENV_2025_06_0004 | JPN | sativa | sativa | CULTIVATED | South America | SAMER | TRUE |
| ENV_2025_06_0005 | JPN | sativa | sativa | CULTIVATED | Scandinavia | SCAND | TRUE |
| ENV_2025_06_0006 | JPN | sativa | sativa | CULTIVATED | South America | SAMER | TRUE |
| ENV_2025_06_0009 | SRB | sativa | sativa | CULTIVATED | Southern & Eastern Europe | SEEUR | TRUE |
| ENV_2025_06_0010 | HRV | sativa | sativa | CULTIVATED | Western & Central Europe | WCEUR | FALSE |
| ENV_2025_06_0011 | SRB | sativa | sativa | CULTIVATED | Western & Central Europe | WCEUR | TRUE |
| ENV_2025_06_0012 | SRB | sativa | sativa | CULTIVATED | Western & Central Europe | WCEUR | FALSE |
| ENV_2025_06_0013 | SRB | sativa | sativa | CULTIVATED | Western & Central Europe | WCEUR | TRUE |
| ENV_2025_06_0015 | ESP | sativa | sativa | CULTIVATED | South Asia & Middle East | SAMEA | TRUE |
| ENV_2025_06_0016 | ESP | sativa | sativa | CULTIVATED | Southern & Eastern Europe | SEEUR | TRUE |
| ENV_2025_06_0017 | HRV | sativa | sativa | CULTIVATED | Western & Central Europe | WCEUR | TRUE |
| ENV_2025_06_0018 | LTU | sativa | sativa | CULTIVATED | Western & Central Europe | WCEUR | TRUE |
| ENV_2025_06_0019 | LTU | sativa | sativa | CULTIVATED | Western & Central Europe | WCEUR | FALSE |
| ENV_2025_06_0020 | LTU | sativa | sativa | CULTIVATED | Western & Central Europe | WCEUR | TRUE |
| ENV_2025_06_0021 | LTU | sativa | sativa | CULTIVATED | Western & Central Europe | WCEUR | TRUE |
| ENV_2025_06_0022 | NZL | sativa | sativa | CULTIVATED | South Asia & Middle East | SAMEA | TRUE |
| ENV_2025_06_0023 | NZL | sativa | sativa | CULTIVATED | South Asia & Middle East | SAMEA | TRUE |
| ENV_2025_06_0024 | NZL | sativa | sativa | CULTIVATED | South Asia & Middle East | SAMEA | TRUE |
| ENV_2025_06_0025 | ESP | sativa | sativa | WILD | Spain | SPAIN | TRUE |
| ENV_2025_06_0026 | ESP | sativa | sativa | WILD | Spain | SPAIN | TRUE |
| ENV_2025_06_0027 | ESP | sativa | sativa | WILD | Spain | SPAIN | TRUE |
| ENV_2025_06_0028 | ESP | sativa | sativa | WILD | Spain | SPAIN | TRUE |
| ENV_2025_06_0029 | ESP | sativa | sativa | WILD | Spain | SPAIN | TRUE |
| ENV_2025_06_0030 | ESP | sativa | sativa | WILD | Spain | SPAIN | TRUE |
| ENV_2025_06_0031 | ESP | sativa | sativa | WILD | Spain | SPAIN | TRUE |
| ENV_2025_06_0033 | IRN | sativa | sativa | CULTIVATED | Central Asia & Near East | CANEA | TRUE |
| ENV_2025_06_0034 | ESP | sativa | sativa | LANDRACE | Southern & Eastern Europe | SEEUR | FALSE |
| ENV_2025_06_0035 | TUR | sativa | sativa | LANDRACE | Southern & Eastern Europe | SEEUR | TRUE |
| ENV_2025_06_0036 | ZAF | sativa | sativa | LANDRACE | South America | SAMER | TRUE |
| ENV_2025_06_0037 | GRC | sativa | sativa | WILD | Caucasus & Mediterranean Basin | CAUME | TRUE |
| ENV_2025_06_0038 | GRC | sativa | sativa | WILD | Caucasus & Mediterranean Basin | CAUME | TRUE |
| ENV_2025_06_0039 | GRC | sativa | sativa | WILD | Caucasus & Mediterranean Basin | CAUME | TRUE |
| ENV_2025_06_0040 | GRC | sativa | sativa | LANDRACE | Southern & Eastern Europe | SEEUR | TRUE |
| ENV_2025_06_0041 | BGR | sativa | sativa | LANDRACE | Southern & Eastern Europe | SEEUR | TRUE |

| code | country | taxon_passport | taxon_dapc | status | cluster | cluster_short | high_confidence |
|---|---|---|---|---|---|---|---|
| ENV_2025_06_0042 | BGR | sativa | sativa | LANDRACE | Southern & Eastern Europe | SEEUR | TRUE |
| ENV_2025_06_0043 | PAK | sativa | sativa | WILD | Irano-Turanian Region | IRTUR | TRUE |
| ENV_2025_06_0046 | ARG | sativa | sativa | LANDRACE | South America | SAMER | TRUE |
| ENV_2025_06_0049 | PER | sativa | sativa | LANDRACE | South America | SAMER | TRUE |
| ENV_2025_06_0050 | PER | sativa | sativa | LANDRACE | South America | SAMER | TRUE |
| ENV_2025_06_0051 | PER | sativa | sativa | CULTIVATED | South America | SAMER | TRUE |
| ENV_2025_06_0052 | ARG | sativa | sativa | LANDRACE | South America | SAMER | TRUE |
| ENV_2025_06_0053 | BGR | sativa | sativa | CULTIVATED | Southern & Eastern Europe | SEEUR | TRUE |
| ENV_2025_06_0054 | BGR | sativa | sativa | LANDRACE | Southern & Eastern Europe | SEEUR | TRUE |
| ENV_2025_06_0055 | BGR | sativa | sativa | LANDRACE | Southern & Eastern Europe | SEEUR | TRUE |
| ENV_2025_06_0056 | NOR | sativa | sativa | CULTIVATED | Southern & Eastern Europe | SEEUR | TRUE |
| ENV_2025_06_0058 | ARG | sativa | sativa | CULTIVATED | South America | SAMER | TRUE |
| ENV_2025_06_0059 | TUR | caerulea | caerulea | UNCERTAIN | Caucasus & Anatolia | CAUAN | TRUE |
| ENV_2025_06_0060 | TUR | caerulea | caerulea | UNCERTAIN | Caucasus & Anatolia | CAUAN | TRUE |
| ENV_2025_06_0062 | TUR | sativa | sativa | LANDRACE | Central Asia & Near East | CANEA | TRUE |
| ENV_2025_06_0063 | TUR | sativa | sativa | WILD | Irano-Turanian Region | IRTUR | TRUE |
| ENV_2025_06_0064 | TUR | sativa | sativa | CULTIVATED | Central Asia & Near East | CANEA | TRUE |
| ENV_2025_06_0065 | FRA | sativa | sativa | CULTIVATED | Western & Central Europe | WCEUR | TRUE |
| ENV_2025_06_0066 | FRA | sativa | sativa | CULTIVATED | Western & Central Europe | WCEUR | TRUE |
| ENV_2025_06_0067 | FRA | sativa | sativa | CULTIVATED | Western & Central Europe | WCEUR | TRUE |
| ENV_2025_06_0068 | FRA | sativa | sativa | CULTIVATED | Western & Central Europe | WCEUR | TRUE |
| ENV_2025_06_0069 | FRA | sativa | sativa | CULTIVATED | Southern & Eastern Europe | SEEUR | FALSE |
| ENV_2025_06_0070 | FRA | sativa | sativa | CULTIVATED | Western & Central Europe | WCEUR | TRUE |
| ENV_2025_06_0071 | CAN | sativa | sativa | CULTIVATED | North America | NAMER | TRUE |
| ENV_2025_06_0072 | SRB | sativa | sativa | CULTIVATED | Southern & Eastern Europe | SEEUR | TRUE |
| EUC_MS_0008 | SWE | sativa | sativa | CULTIVATED | Western & Central Europe | WCEUR | TRUE |
| EUC_MS_001 | FRA | sativa | sativa | CULTIVATED | Western & Central Europe | WCEUR | TRUE |
| EUC_MS_0013 | SRB | sativa | sativa | CULTIVATED | Southern & Eastern Europe | SEEUR | TRUE |
| EUC_MS_002 | FRA | sativa | sativa | CULTIVATED | Western & Central Europe | WCEUR | TRUE |
| EUC_MS_003 | FRA | sativa | sativa | CULTIVATED | Western & Central Europe | WCEUR | TRUE |
| EUC_MS_004 | SRB | sativa | sativa | CULTIVATED | Southern & Eastern Europe | SEEUR | TRUE |
| EUC_MS_0056 | FRA | sativa | sativa | LANDRACE | Southern & Eastern Europe | SEEUR | TRUE |
| EUC_MS_006 | FRA | sativa | sativa | CULTIVATED | Western & Central Europe | WCEUR | TRUE |
| EUC_MS_0064 | FRA | sativa | sativa | CULTIVATED | Western & Central Europe | WCEUR | TRUE |
| EUC_MS_007 | FRA | sativa | sativa | CULTIVATED | Western & Central Europe | WCEUR | TRUE |

| code | country | taxon_passport | taxon_dapc | status | cluster | cluster_short | high_confidence |
|---|---|---|---|---|---|---|---|
| EUC_MS_0084 | FRA | sativa | sativa | CULTIVATED | Western & Central Europe | WCEUR | FALSE |
| EUC_MS_009 | FRA | sativa | sativa | CULTIVATED | Western & Central Europe | WCEUR | TRUE |
| EUC_MS_010 | FRA | sativa | sativa | CULTIVATED | Western & Central Europe | WCEUR | TRUE |
| EUC_MS_0104 | ROU | sativa | sativa | CULTIVATED | Western & Central Europe | WCEUR | FALSE |
| EUC_MS_011 | FRA | sativa | sativa | CULTIVATED | Western & Central Europe | WCEUR | TRUE |
| EUC_MS_0110 | HUN | sativa | sativa | CULTIVATED | Southern & Eastern Europe | SEEUR | TRUE |
| EUC_MS_0111 | HUN | sativa | sativa | CULTIVATED | Southern & Eastern Europe | SEEUR | TRUE |
| EUC_MS_0118 | CZE | sativa | sativa | CULTIVATED | Western & Central Europe | WCEUR | FALSE |
| EUC_MS_012 | CZE | sativa | sativa | CULTIVATED | Southern & Eastern Europe | SEEUR | FALSE |
| EUC_MS_0122 | CZE | sativa | sativa | CULTIVATED | Western & Central Europe | WCEUR | TRUE |
| EUC_MS_0126 | SVK | sativa | sativa | CULTIVATED | Southern & Eastern Europe | SEEUR | TRUE |
| EUC_MS_0133 | SRB | sativa | sativa | CULTIVATED | North America | NAMER | TRUE |
| EUC_MS_014 | SRB | sativa | sativa | CULTIVATED | Western & Central Europe | WCEUR | FALSE |
| EUC_MS_0152 | USA | sativa | sativa | CULTIVATED | North America | NAMER | FALSE |
| EUC_MS_016 | DNK | sativa | sativa | CULTIVATED | Western & Central Europe | WCEUR | TRUE |
| EUC_MS_0162 | SRB | sativa | sativa | CULTIVATED | Southern & Eastern Europe | SEEUR | TRUE |
| EUC_MS_017 | CZE | sativa | sativa | CULTIVATED | Western & Central Europe | WCEUR | FALSE |
| EUC_MS_018 | CZE | sativa | sativa | CULTIVATED | Western & Central Europe | WCEUR | FALSE |
| EUC_MS_019 | FRA | sativa | sativa | CULTIVATED | Western & Central Europe | WCEUR | TRUE |
| EUC_MS_020 | FRA | sativa | sativa | LANDRACE | Western & Central Europe | WCEUR | TRUE |
| EUC_MS_021 | FRA | sativa | sativa | CULTIVATED | Western & Central Europe | WCEUR | TRUE |
| EUC_MS_022 | FRA | sativa | sativa | CULTIVATED | Western & Central Europe | WCEUR | TRUE |
| EUC_MS_023 | FRA | sativa | sativa | CULTIVATED | Western & Central Europe | WCEUR | TRUE |
| EUC_MS_024 | FRA | sativa | sativa | CULTIVATED | Southern & Eastern Europe | SEEUR | TRUE |
| EUC_MS_025 | FRA | sativa | sativa | CULTIVATED | Western & Central Europe | WCEUR | TRUE |
| EUC_MS_0252 | USA | sativa | sativa | CULTIVATED | North America | NAMER | TRUE |
| EUC_MS_0257 | USA | sativa | sativa | CULTIVATED | North America | NAMER | TRUE |
| EUC_MS_026 | FRA | sativa | sativa | CULTIVATED | Western & Central Europe | WCEUR | FALSE |
| EUC_MS_027 | FRA | sativa | sativa | CULTIVATED | Western & Central Europe | WCEUR | TRUE |
| EUC_MS_0271 | USA | sativa | sativa | CULTIVATED | North America | NAMER | TRUE |
| EUC_MS_029 | FRA | sativa | sativa | CULTIVATED | Western & Central Europe | WCEUR | FALSE |
| EUC_MS_030 | FRA | sativa | sativa | CULTIVATED | Southern & Eastern Europe | SEEUR | TRUE |
| EUC_MS_031 | FRA | sativa | sativa | CULTIVATED | Western & Central Europe | WCEUR | TRUE |
| EUC_MS_0312 | ARG | sativa | sativa | CULTIVATED | North America | NAMER | TRUE |
| EUC_MS_032 | FRA | sativa | sativa | CULTIVATED | Western & Central Europe | WCEUR | TRUE |

| code | country | taxon_passport | taxon_dapc | status | cluster | cluster_short | high_confidence |
|---|---|---|---|---|---|---|---|
| EUC_MS_033 | FRA | sativa | sativa | CULTIVATED | Western & Central Europe | WCEUR | TRUE |
| EUC_MS_0346 | DEU | sativa | sativa | CULTIVATED | Western & Central Europe | WCEUR | TRUE |
| EUC_MS_035 | FRA | sativa | sativa | CULTIVATED | Southern & Eastern Europe | SEEUR | TRUE |
| EUC_MS_036 | FRA | sativa | sativa | LANDRACE | Western & Central Europe | WCEUR | TRUE |
| EUC_MS_0362 | FRA | sativa | sativa | CULTIVATED | Western & Central Europe | WCEUR | TRUE |
| EUC_MS_037 | FRA | sativa | sativa | LANDRACE | Western & Central Europe | WCEUR | TRUE |
| EUC_MS_0376 | ROU | sativa | sativa | CULTIVATED | North America | NAMER | FALSE |
| EUC_MS_0377 | ROU | sativa | sativa | CULTIVATED | Western & Central Europe | WCEUR | FALSE |
| EUC_MS_038 | FRA | sativa | sativa | LANDRACE | Western & Central Europe | WCEUR | TRUE |
| EUC_MS_0382 | FRA | sativa | sativa | CULTIVATED | Southern & Eastern Europe | SEEUR | TRUE |
| EUC_MS_0385 | DEU | sativa | sativa | CULTIVATED | Western & Central Europe | WCEUR | TRUE |
| EUC_MS_039 | FRA | sativa | sativa | LANDRACE | Western & Central Europe | WCEUR | TRUE |
| EUC_MS_040 | FRA | sativa | sativa | LANDRACE | Southern & Eastern Europe | SEEUR | FALSE |
| EUC_MS_041 | FRA | sativa | sativa | LANDRACE | Southern & Eastern Europe | SEEUR | TRUE |
| EUC_MS_042 | FRA | sativa | sativa | CULTIVATED | Southern & Eastern Europe | SEEUR | FALSE |
| EUC_MS_043 | FRA | sativa | sativa | CULTIVATED | Western & Central Europe | WCEUR | TRUE |
| EUC_MS_044 | FRA | sativa | sativa | CULTIVATED | Western & Central Europe | WCEUR | TRUE |
| EUC_MS_045 | FRA | sativa | sativa | CULTIVATED | Western & Central Europe | WCEUR | TRUE |
| EUC_MS_046 | FRA | sativa | sativa | CULTIVATED | Southern & Eastern Europe | SEEUR | TRUE |
| EUC_MS_047 | FRA | sativa | sativa | CULTIVATED | Western & Central Europe | WCEUR | TRUE |
| EUC_MS_048 | FRA | sativa | sativa | CULTIVATED | Western & Central Europe | WCEUR | TRUE |
| EUC_MS_049 | FRA | sativa | sativa | CULTIVATED | Western & Central Europe | WCEUR | TRUE |
| EUC_MS_050 | FRA | sativa | sativa | LANDRACE | Southern & Eastern Europe | SEEUR | TRUE |
| EUC_MS_051 | FRA | sativa | sativa | CULTIVATED | Western & Central Europe | WCEUR | TRUE |
| EUC_MS_052 | FRA | sativa | sativa | CULTIVATED | Western & Central Europe | WCEUR | TRUE |
| EUC_MS_053 | FRA | sativa | sativa | LANDRACE | Southern & Eastern Europe | SEEUR | TRUE |
| EUC_MS_054 | FRA | sativa | sativa | CULTIVATED | Scandinavia | SCAND | TRUE |
| EUC_MS_055 | FRA | sativa | sativa | CULTIVATED | Western & Central Europe | WCEUR | TRUE |
| EUC_MS_057 | FRA | sativa | sativa | CULTIVATED | Western & Central Europe | WCEUR | TRUE |
| EUC_MS_058 | FRA | sativa | sativa | CULTIVATED | Western & Central Europe | WCEUR | TRUE |
| EUC_MS_059 | FRA | sativa | sativa | CULTIVATED | Western & Central Europe | WCEUR | TRUE |
| EUC_MS_060 | FRA | sativa | sativa | CULTIVATED | Western & Central Europe | WCEUR | TRUE |
| EUC_MS_061 | FRA | sativa | sativa | CULTIVATED | Western & Central Europe | WCEUR | TRUE |
| EUC_MS_062 | FRA | sativa | sativa | CULTIVATED | Western & Central Europe | WCEUR | TRUE |
| EUC_MS_063 | FRA | sativa | sativa | CULTIVATED | Western & Central Europe | WCEUR | TRUE |

| code | country | taxon_passport | taxon_dapc | status | cluster | cluster_short | high_confidence |
|---|---|---|---|---|---|---|---|
| EUC_MS_065 | FRA | sativa | sativa | CULTIVATED | Western & Central Europe | WCEUR | TRUE |
| EUC_MS_066 | FRA | sativa | sativa | CULTIVATED | Western & Central Europe | WCEUR | TRUE |
| EUC_MS_067 | FRA | sativa | sativa | CULTIVATED | Western & Central Europe | WCEUR | TRUE |
| EUC_MS_068 | FRA | sativa | sativa | CULTIVATED | Western & Central Europe | WCEUR | TRUE |
| EUC_MS_069 | FRA | sativa | sativa | CULTIVATED | Southern & Eastern Europe | SEEUR | TRUE |
| EUC_MS_070 | FRA | sativa | sativa | CULTIVATED | Western & Central Europe | WCEUR | TRUE |
| EUC_MS_071 | FRA | sativa | sativa | CULTIVATED | Western & Central Europe | WCEUR | TRUE |
| EUC_MS_072 | FRA | sativa | sativa | CULTIVATED | Western & Central Europe | WCEUR | TRUE |
| EUC_MS_073 | FRA | sativa | sativa | CULTIVATED | Western & Central Europe | WCEUR | TRUE |
| EUC_MS_074 | FRA | sativa | sativa | CULTIVATED | Western & Central Europe | WCEUR | TRUE |
| EUC_MS_075 | FRA | sativa | sativa | CULTIVATED | Western & Central Europe | WCEUR | TRUE |
| EUC_MS_076 | FRA | sativa | sativa | CULTIVATED | Western & Central Europe | WCEUR | TRUE |
| EUC_MS_077 | FRA | sativa | sativa | CULTIVATED | Western & Central Europe | WCEUR | TRUE |
| EUC_MS_078 | FRA | sativa | sativa | CULTIVATED | Western & Central Europe | WCEUR | TRUE |
| EUC_MS_079 | FRA | sativa | sativa | CULTIVATED | Western & Central Europe | WCEUR | TRUE |
| EUC_MS_080 | FRA | sativa | sativa | CULTIVATED | Western & Central Europe | WCEUR | TRUE |
| EUC_MS_081 | FRA | sativa | sativa | CULTIVATED | Western & Central Europe | WCEUR | TRUE |
| EUC_MS_082 | FRA | sativa | sativa | CULTIVATED | Western & Central Europe | WCEUR | TRUE |
| EUC_MS_083 | FRA | sativa | sativa | CULTIVATED | Southern & Eastern Europe | SEEUR | TRUE |
| EUC_MS_085 | FRA | sativa | sativa | CULTIVATED | Western & Central Europe | WCEUR | TRUE |
| EUC_MS_086 | FRA | sativa | sativa | CULTIVATED | North America | NAMER | FALSE |
| EUC_MS_087 | FRA | sativa | sativa | CULTIVATED | Western & Central Europe | WCEUR | TRUE |
| EUC_MS_088 | FRA | sativa | sativa | CULTIVATED | Western & Central Europe | WCEUR | TRUE |
| EUC_MS_089 | FRA | sativa | sativa | CULTIVATED | Western & Central Europe | WCEUR | TRUE |
| EUC_MS_090 | FRA | sativa | sativa | CULTIVATED | Western & Central Europe | WCEUR | TRUE |
| EUC_MS_091 | FRA | sativa | sativa | CULTIVATED | Western & Central Europe | WCEUR | TRUE |
| EUC_MS_092 | FRA | sativa | sativa | CULTIVATED | Western & Central Europe | WCEUR | TRUE |
| EUC_MS_093 | FRA | sativa | sativa | CULTIVATED | Western & Central Europe | WCEUR | TRUE |
| EUC_MS_094 | FRA | sativa | sativa | CULTIVATED | Western & Central Europe | WCEUR | TRUE |
| EUC_MS_095 | FRA | sativa | sativa | CULTIVATED | Western & Central Europe | WCEUR | TRUE |
| EUC_MS_096 | FRA | sativa | sativa | CULTIVATED | Western & Central Europe | WCEUR | TRUE |
| EUC_MS_097 | FRA | sativa | sativa | CULTIVATED | Western & Central Europe | WCEUR | TRUE |
| EUC_MS_099 | FRA | sativa | sativa | CULTIVATED | Western & Central Europe | WCEUR | TRUE |
| EUC_MS_100 | ROU | sativa | sativa | CULTIVATED | Western & Central Europe | WCEUR | TRUE |
| EUC_MS_1009 | NA | sativa | sativa | CULTIVATED | Western & Central Europe | WCEUR | TRUE |

| code | country | taxon_passport | taxon_dapc | status | cluster | cluster_short | high_confidence |
|---|---|---|---|---|---|---|---|
| EUC_MS_101 | ROU | sativa | sativa | CULTIVATED | Western & Central Europe | WCEUR | FALSE |
| EUC_MS_1010 | NA | sativa | sativa | CULTIVATED | Western & Central Europe | WCEUR | TRUE |
| EUC_MS_1011 | NA | sativa | sativa | CULTIVATED | Western & Central Europe | WCEUR | TRUE |
| EUC_MS_1012 | NA | sativa | sativa | CULTIVATED | Western & Central Europe | WCEUR | TRUE |
| EUC_MS_1013 | NA | sativa | sativa | CULTIVATED | Western & Central Europe | WCEUR | TRUE |
| EUC_MS_1014 | NA | sativa | sativa | CULTIVATED | Western & Central Europe | WCEUR | TRUE |
| EUC_MS_1015 | NA | sativa | sativa | CULTIVATED | Western & Central Europe | WCEUR | TRUE |
| EUC_MS_1016 | NA | sativa | sativa | CULTIVATED | Western & Central Europe | WCEUR | TRUE |
| EUC_MS_1017 | NA | sativa | sativa | CULTIVATED | South Asia & Middle East | SAMEA | TRUE |
| EUC_MS_1019 | RUS | falcata | falcata | WILD | Northern Eurasia | NEURA | FALSE |
| EUC_MS_102 | ROU | sativa | sativa | CULTIVATED | Western & Central Europe | WCEUR | FALSE |
| EUC_MS_1026 | ESP | sativa | sativa | WILD | South Asia & Arabian Peninsula | SAARA | FALSE |
| EUC_MS_1027 | ESP | sativa | sativa | WILD | Caucasus & Mediterranean Basin | CAUME | TRUE |
| EUC_MS_103 | ROU | sativa | sativa | CULTIVATED | Western & Central Europe | WCEUR | TRUE |
| EUC_MS_1030 | FRA | sativa | sativa | LANDRACE | South Asia & Middle East | SAMEA | TRUE |
| EUC_MS_1031 | MAR | sativa | sativa | LANDRACE | South Asia & Middle East | SAMEA | TRUE |
| EUC_MS_1032 | MAR | sativa | sativa | LANDRACE | South Asia & Middle East | SAMEA | TRUE |
| EUC_MS_1033 | MAR | sativa | sativa | LANDRACE | South Asia & Middle East | SAMEA | FALSE |
| EUC_MS_1034 | MAR | sativa | sativa | LANDRACE | South America | SAMER | TRUE |
| EUC_MS_1035 | NA | sativa | sativa | CULTIVATED | South Asia & Middle East | SAMEA | TRUE |
| EUC_MS_1036 | NA | sativa | sativa | CULTIVATED | South Asia & Middle East | SAMEA | TRUE |
| EUC_MS_105 | ROU | sativa | sativa | CULTIVATED | Western & Central Europe | WCEUR | TRUE |
| EUC_MS_106 | ROU | sativa | sativa | CULTIVATED | Western & Central Europe | WCEUR | TRUE |
| EUC_MS_107 | ROU | sativa | sativa | CULTIVATED | Western & Central Europe | WCEUR | FALSE |
| EUC_MS_108 | HUN | sativa | sativa | CULTIVATED | Southern & Eastern Europe | SEEUR | TRUE |
| EUC_MS_109 | HUN | sativa | sativa | CULTIVATED | Southern & Eastern Europe | SEEUR | FALSE |
| EUC_MS_112 | HUN | sativa | sativa | CULTIVATED | Scandinavia | SCAND | TRUE |
| EUC_MS_113 | CZE | sativa | sativa | CULTIVATED | Western & Central Europe | WCEUR | TRUE |
| EUC_MS_114 | CZE | sativa | sativa | CULTIVATED | Southern & Eastern Europe | SEEUR | TRUE |
| EUC_MS_115 | CZE | sativa | sativa | CULTIVATED | Western & Central Europe | WCEUR | TRUE |
| EUC_MS_116 | CZE | sativa | sativa | CULTIVATED | Southern & Eastern Europe | SEEUR | FALSE |
| EUC_MS_117 | HUN | sativa | sativa | CULTIVATED | Southern & Eastern Europe | SEEUR | TRUE |
| EUC_MS_119 | CZE | sativa | sativa | CULTIVATED | Western & Central Europe | WCEUR | TRUE |
| EUC_MS_120 | CZE | sativa | sativa | CULTIVATED | Western & Central Europe | WCEUR | TRUE |
| EUC_MS_121 | CZE | sativa | sativa | CULTIVATED | Western & Central Europe | WCEUR | FALSE |

| code | country | taxon_passport | taxon_dapc | status | cluster | cluster_short | high_confidence |
|---|---|---|---|---|---|---|---|
| EUC_MS_123 | CZE | sativa | sativa | CULTIVATED | Western & Central Europe | WCEUR | TRUE |
| EUC_MS_124 | SVK | sativa | sativa | CULTIVATED | Western & Central Europe | WCEUR | FALSE |
| EUC_MS_125 | SVK | sativa | sativa | CULTIVATED | Southern & Eastern Europe | SEEUR | TRUE |
| EUC_MS_127 | SVK | sativa | sativa | CULTIVATED | Western & Central Europe | WCEUR | TRUE |
| EUC_MS_128 | SRB | sativa | sativa | CULTIVATED | South Asia & Middle East | SAMEA | FALSE |
| EUC_MS_129 | SRB | sativa | sativa | CULTIVATED | Southern & Eastern Europe | SEEUR | TRUE |
| EUC_MS_130 | SRB | sativa | sativa | CULTIVATED | Southern & Eastern Europe | SEEUR | TRUE |
| EUC_MS_131 | SRB | sativa | sativa | CULTIVATED | Southern & Eastern Europe | SEEUR | TRUE |
| EUC_MS_132 | SRB | sativa | sativa | CULTIVATED | Southern & Eastern Europe | SEEUR | TRUE |
| EUC_MS_134 | SRB | sativa | sativa | CULTIVATED | Southern & Eastern Europe | SEEUR | TRUE |
| EUC_MS_135 | SRB | sativa | sativa | CULTIVATED | South Asia & Middle East | SAMEA | TRUE |
| EUC_MS_136 | SRB | sativa | sativa | CULTIVATED | Southern & Eastern Europe | SEEUR | TRUE |
| EUC_MS_137 | SRB | sativa | sativa | CULTIVATED | Western & Central Europe | WCEUR | TRUE |
| EUC_MS_138 | SRB | sativa | sativa | CULTIVATED | Western & Central Europe | WCEUR | TRUE |
| EUC_MS_139 | SRB | sativa | sativa | CULTIVATED | Western & Central Europe | WCEUR | TRUE |
| EUC_MS_140 | SRB | sativa | sativa | CULTIVATED | Western & Central Europe | WCEUR | FALSE |
| EUC_MS_141 | SRB | sativa | sativa | CULTIVATED | Southern & Eastern Europe | SEEUR | TRUE |
| EUC_MS_142 | SRB | sativa | sativa | CULTIVATED | Western & Central Europe | WCEUR | TRUE |
| EUC_MS_143 | SRB | sativa | sativa | CULTIVATED | Western & Central Europe | WCEUR | FALSE |
| EUC_MS_144 | SRB | sativa | sativa | CULTIVATED | Southern & Eastern Europe | SEEUR | TRUE |
| EUC_MS_145 | SRB | sativa | sativa | CULTIVATED | Southern & Eastern Europe | SEEUR | TRUE |
| EUC_MS_146 | SRB | sativa | sativa | CULTIVATED | Southern & Eastern Europe | SEEUR | TRUE |
| EUC_MS_147 | SRB | sativa | sativa | CULTIVATED | Southern & Eastern Europe | SEEUR | TRUE |
| EUC_MS_148 | SRB | sativa | sativa | CULTIVATED | Western & Central Europe | WCEUR | TRUE |
| EUC_MS_149 | SRB | sativa | sativa | CULTIVATED | North America | NAMER | TRUE |
| EUC_MS_150 | USA | sativa | sativa | CULTIVATED | Western & Central Europe | WCEUR | TRUE |
| EUC_MS_151 | USA | sativa | sativa | CULTIVATED | North America | NAMER | TRUE |
| EUC_MS_153 | USA | sativa | sativa | CULTIVATED | North America | NAMER | FALSE |
| EUC_MS_154 | ROU | sativa | sativa | CULTIVATED | Western & Central Europe | WCEUR | FALSE |
| EUC_MS_155 | ROU | sativa | sativa | CULTIVATED | North America | NAMER | FALSE |
| EUC_MS_156 | ROU | sativa | sativa | CULTIVATED | Southern & Eastern Europe | SEEUR | FALSE |
| EUC_MS_157 | SRB | sativa | sativa | CULTIVATED | Southern & Eastern Europe | SEEUR | TRUE |
| EUC_MS_158 | SRB | sativa | sativa | CULTIVATED | North America | NAMER | TRUE |
| EUC_MS_159 | SRB | sativa | sativa | CULTIVATED | North America | NAMER | TRUE |
| EUC_MS_160 | SRB | sativa | sativa | CULTIVATED | South Asia & Middle East | SAMEA | TRUE |

| code | country | taxon_passport | taxon_dapc | status | cluster | cluster_short | high_confidence |
|---|---|---|---|---|---|---|---|
| EUC_MS_161 | SRB | sativa | sativa | CULTIVATED | Southern & Eastern Europe | SEEUR | TRUE |
| EUC_MS_163 | IRN | sativa | sativa | CULTIVATED | Central Asia & Near East | CANEA | TRUE |
| EUC_MS_164 | SRB | sativa | sativa | CULTIVATED | Southern & Eastern Europe | SEEUR | TRUE |
| EUC_MS_165 | SRB | sativa | sativa | CULTIVATED | Southern & Eastern Europe | SEEUR | TRUE |
| EUC_MS_166 | SRB | sativa | sativa | CULTIVATED | Southern & Eastern Europe | SEEUR | TRUE |
| EUC_MS_167 | SRB | sativa | sativa | CULTIVATED | Southern & Eastern Europe | SEEUR | TRUE |
| EUC_MS_168 | SRB | sativa | sativa | CULTIVATED | Southern & Eastern Europe | SEEUR | TRUE |
| EUC_MS_169 | SRB | sativa | sativa | CULTIVATED | Southern & Eastern Europe | SEEUR | FALSE |
| EUC_MS_170 | SRB | sativa | sativa | CULTIVATED | Southern & Eastern Europe | SEEUR | TRUE |
| EUC_MS_171 | SRB | sativa | sativa | CULTIVATED | Western & Central Europe | WCEUR | TRUE |
| EUC_MS_172 | SRB | sativa | sativa | CULTIVATED | Southern & Eastern Europe | SEEUR | TRUE |
| EUC_MS_173 | SRB | sativa | sativa | CULTIVATED | Western & Central Europe | WCEUR | TRUE |
| EUC_MS_174 | SRB | sativa | sativa | CULTIVATED | Southern & Eastern Europe | SEEUR | TRUE |
| EUC_MS_175 | SRB | sativa | sativa | CULTIVATED | Southern & Eastern Europe | SEEUR | TRUE |
| EUC_MS_176 | SRB | sativa | sativa | CULTIVATED | Southern & Eastern Europe | SEEUR | TRUE |
| EUC_MS_177 | SRB | sativa | sativa | CULTIVATED | North America | NAMER | FALSE |
| EUC_MS_178 | SRB | sativa | sativa | CULTIVATED | Southern & Eastern Europe | SEEUR | FALSE |
| EUC_MS_179 | SRB | sativa | sativa | CULTIVATED | Southern & Eastern Europe | SEEUR | TRUE |
| EUC_MS_180 | SRB | sativa | sativa | CULTIVATED | Southern & Eastern Europe | SEEUR | TRUE |
| EUC_MS_181 | SRB | sativa | sativa | CULTIVATED | Southern & Eastern Europe | SEEUR | TRUE |
| EUC_MS_182 | SRB | sativa | sativa | CULTIVATED | Southern & Eastern Europe | SEEUR | TRUE |
| EUC_MS_183 | SWE | sativa | sativa | CULTIVATED | Western & Central Europe | WCEUR | TRUE |
| EUC_MS_184 | SWE | sativa | sativa | CULTIVATED | Western & Central Europe | WCEUR | TRUE |
| EUC_MS_185 | SWE | sativa | sativa | CULTIVATED | Western & Central Europe | WCEUR | TRUE |
| EUC_MS_186 | SWE | sativa | sativa | CULTIVATED | Western & Central Europe | WCEUR | TRUE |
| EUC_MS_187 | SWE | sativa | sativa | CULTIVATED | Western & Central Europe | WCEUR | TRUE |
| EUC_MS_188 | SWE | sativa | sativa | CULTIVATED | Western & Central Europe | WCEUR | TRUE |
| EUC_MS_189 | SWE | sativa | sativa | CULTIVATED | Western & Central Europe | WCEUR | TRUE |
| EUC_MS_190 | SWE | sativa | sativa | CULTIVATED | Western & Central Europe | WCEUR | TRUE |
| EUC_MS_191 | SWE | sativa | sativa | CULTIVATED | Western & Central Europe | WCEUR | TRUE |
| EUC_MS_192 | SWE | sativa | sativa | CULTIVATED | Western & Central Europe | WCEUR | TRUE |
| EUC_MS_193 | SWE | sativa | sativa | CULTIVATED | Western & Central Europe | WCEUR | TRUE |
| EUC_MS_194 | SWE | sativa | sativa | CULTIVATED | Western & Central Europe | WCEUR | TRUE |
| EUC_MS_195 | SWE | sativa | sativa | CULTIVATED | Western & Central Europe | WCEUR | TRUE |
| EUC_MS_196 | SWE | sativa | sativa | CULTIVATED | Western & Central Europe | WCEUR | TRUE |

| code | country | taxon_passport | taxon_dapc | status | cluster | cluster_short | high_confidence |
|---|---|---|---|---|---|---|---|
| EUC_MS_197 | SWE | sativa | sativa | CULTIVATED | Western & Central Europe | WCEUR | TRUE |
| EUC_MS_198 | ROU | sativa | sativa | CULTIVATED | North America | NAMER | TRUE |
| EUC_MS_199 | ROU | sativa | sativa | CULTIVATED | North America | NAMER | TRUE |
| EUC_MS_200 | POL | sativa | sativa | CULTIVATED | Western & Central Europe | WCEUR | TRUE |
| EUC_MS_201 | SWE | sativa | sativa | CULTIVATED | Western & Central Europe | WCEUR | TRUE |
| EUC_MS_202 | SWE | sativa | sativa | CULTIVATED | Western & Central Europe | WCEUR | TRUE |
| EUC_MS_203 | SWE | sativa | sativa | CULTIVATED | Western & Central Europe | WCEUR | TRUE |
| EUC_MS_204 | SWE | sativa | sativa | CULTIVATED | South Asia & Middle East | SAMEA | TRUE |
| EUC_MS_205 | SWE | sativa | sativa | CULTIVATED | North America | NAMER | TRUE |
| EUC_MS_206 | SWE | sativa | sativa | CULTIVATED | Southern & Eastern Europe | SEEUR | FALSE |
| EUC_MS_208 | SWE | sativa | sativa | CULTIVATED | Scandinavia | SCAND | FALSE |
| EUC_MS_209 | BGR | sativa | sativa | CULTIVATED | Southern & Eastern Europe | SEEUR | FALSE |
| EUC_MS_210 | BGR | sativa | sativa | CULTIVATED | Western & Central Europe | WCEUR | FALSE |
| EUC_MS_211 | BGR | sativa | sativa | CULTIVATED | Southern & Eastern Europe | SEEUR | TRUE |
| EUC_MS_212 | BGR | sativa | sativa | CULTIVATED | Southern & Eastern Europe | SEEUR | FALSE |
| EUC_MS_214 | GBR | sativa | sativa | CULTIVATED | Western & Central Europe | WCEUR | FALSE |
| EUC_MS_215 | GBR | sativa | sativa | CULTIVATED | Western & Central Europe | WCEUR | TRUE |
| EUC_MS_216 | ITA | sativa | sativa | CULTIVATED | Southern & Eastern Europe | SEEUR | TRUE |
| EUC_MS_217 | ITA | sativa | sativa | CULTIVATED | Southern & Eastern Europe | SEEUR | TRUE |
| EUC_MS_218 | ITA | sativa | sativa | CULTIVATED | Southern & Eastern Europe | SEEUR | TRUE |
| EUC_MS_2191 | transmitted by CHN | sativa | sativa | CULTIVATED | Western & Central Europe | WCEUR | TRUE |
| EUC_MS_2192 | transmitted by CHN | sativa | sativa | CULTIVATED | North America | NAMER | TRUE |
| EUC_MS_2193 | transmitted by CHN | sativa | sativa | CULTIVATED | North America | NAMER | TRUE |
| EUC_MS_2194 | transmitted by CHN | sativa | sativa | CULTIVATED | North America | NAMER | TRUE |
| EUC_MS_2195 | transmitted by CHN | sativa | sativa | CULTIVATED | South Asia & Middle East | SAMEA | TRUE |
| EUC_MS_2196 | transmitted by CHN | sativa | sativa | CULTIVATED | North America | NAMER | TRUE |
| EUC_MS_2197 | transmitted by CHN | sativa | sativa | CULTIVATED | North America | NAMER | TRUE |
| EUC_MS_2198 | transmitted by CHN | sativa | sativa | CULTIVATED | South Asia & Middle East | SAMEA | TRUE |
| EUC_MS_2199 | transmitted by CHN | sativa | sativa | CULTIVATED | South Asia & Middle East | SAMEA | TRUE |
| EUC_MS_220 | ITA | sativa | sativa | CULTIVATED | Southern & Eastern Europe | SEEUR | TRUE |
| EUC_MS_2200 | transmitted by CHN | sativa | sativa | CULTIVATED | North America | NAMER | TRUE |
| EUC_MS_2201 | transmitted by CHN | sativa | sativa | CULTIVATED | North America | NAMER | TRUE |
| EUC_MS_2202 | transmitted by CHN | sativa | sativa | CULTIVATED | North America | NAMER | TRUE |
| EUC_MS_2203 | transmitted by CHN | sativa | sativa | CULTIVATED | South Asia & Middle East | SAMEA | TRUE |
| EUC_MS_2204 | transmitted by CHN | sativa | sativa | CULTIVATED | South Asia & Middle East | SAMEA | TRUE |

| code | country | taxon_passport | taxon_dapc | status | cluster | cluster_short | high_confidence |
|---|---|---|---|---|---|---|---|
| EUC_MS_2205 | transmitted by CHN | sativa | sativa | CULTIVATED | Southern & Eastern Europe | SEEUR | TRUE |
| EUC_MS_2206 | transmitted by CHN | sativa | sativa | CULTIVATED | North America | NAMER | TRUE |
| EUC_MS_2207 | transmitted by CHN | sativa | sativa | CULTIVATED | North America | NAMER | TRUE |
| EUC_MS_2208 | transmitted by CHN | sativa | sativa | CULTIVATED | South Asia & Middle East | SAMEA | TRUE |
| EUC_MS_2209 | transmitted by CHN | sativa | sativa | CULTIVATED | South Asia & Middle East | SAMEA | TRUE |
| EUC_MS_221 | ITA | sativa | sativa | CULTIVATED | Southern & Eastern Europe | SEEUR | TRUE |
| EUC_MS_2210 | transmitted by CHN | sativa | sativa | CULTIVATED | North America | NAMER | TRUE |
| EUC_MS_2211 | transmitted by CHN | sativa | sativa | CULTIVATED | North America | NAMER | TRUE |
| EUC_MS_2212 | transmitted by CHN | sativa | sativa | CULTIVATED | North America | NAMER | TRUE |
| EUC_MS_2213 | transmitted by CHN | sativa | sativa | CULTIVATED | Southern & Eastern Europe | SEEUR | TRUE |
| EUC_MS_2214 | transmitted by CHN | sativa | sativa | CULTIVATED | South Asia & Middle East | SAMEA | TRUE |
| EUC_MS_2215 | transmitted by CHN | sativa | sativa | CULTIVATED | Southern & Eastern Europe | SEEUR | TRUE |
| EUC_MS_2216 | transmitted by CHN | sativa | sativa | CULTIVATED | North America | NAMER | TRUE |
| EUC_MS_2217 | transmitted by CHN | sativa | sativa | CULTIVATED | Southern & Eastern Europe | SEEUR | TRUE |
| EUC_MS_2218 | transmitted by CHN | sativa | sativa | CULTIVATED | Southern & Eastern Europe | SEEUR | FALSE |
| EUC_MS_2219 | transmitted by CHN | sativa | sativa | CULTIVATED | South Asia & Middle East | SAMEA | TRUE |
| EUC_MS_222 | ITA | sativa | sativa | CULTIVATED | Southern & Eastern Europe | SEEUR | TRUE |
| EUC_MS_2220 | transmitted by CHN | sativa | sativa | CULTIVATED | South Asia & Middle East | SAMEA | TRUE |
| EUC_MS_2221 | transmitted by CHN | sativa | sativa | CULTIVATED | North America | NAMER | TRUE |
| EUC_MS_2222 | transmitted by CHN | sativa | sativa | CULTIVATED | North America | NAMER | TRUE |
| EUC_MS_2223 | transmitted by CHN | sativa | sativa | CULTIVATED | East Asia | EASIA | TRUE |
| EUC_MS_2224 | transmitted by CHN | sativa | sativa | CULTIVATED | South Asia & Middle East | SAMEA | FALSE |
| EUC_MS_2225 | transmitted by CHN | sativa | sativa | CULTIVATED | East Asia | EASIA | TRUE |
| EUC_MS_2226 | transmitted by CHN | sativa | sativa | CULTIVATED | East Asia | EASIA | TRUE |
| EUC_MS_2228 | transmitted by CHN | sativa | sativa | CULTIVATED | East Asia | EASIA | TRUE |
| EUC_MS_2229 | transmitted by CHN | sativa | sativa | CULTIVATED | East Asia | EASIA | TRUE |
| EUC_MS_223 | ITA | sativa | sativa | CULTIVATED | Western & Central Europe | WCEUR | FALSE |
| EUC_MS_2230 | transmitted by CHN | sativa | sativa | CULTIVATED | South Asia & Middle East | SAMEA | TRUE |
| EUC_MS_2231 | transmitted by CHN | sativa | sativa | CULTIVATED | South Asia & Middle East | SAMEA | TRUE |
| EUC_MS_2232 | transmitted by CHN | sativa | sativa | CULTIVATED | North America | NAMER | TRUE |
| EUC_MS_2233 | transmitted by CHN | sativa | sativa | CULTIVATED | North America | NAMER | TRUE |
| EUC_MS_2234 | transmitted by CHN | sativa | sativa | CULTIVATED | North America | NAMER | TRUE |
| EUC_MS_2235 | transmitted by CHN | sativa | sativa | CULTIVATED | Southern & Eastern Europe | SEEUR | TRUE |
| EUC_MS_2236 | transmitted by CHN | sativa | sativa | CULTIVATED | Western & Central Europe | WCEUR | TRUE |
| EUC_MS_2237 | transmitted by CHN | sativa | sativa | CULTIVATED | East Asia | EASIA | TRUE |

| code | country | taxon_passport | taxon_dapc | status | cluster | cluster_short | high_confidence |
|---|---|---|---|---|---|---|---|
| EUC_MS_2238 | transmitted by CHN | sativa | sativa | CULTIVATED | Southern & Eastern Europe | SEEUR | TRUE |
| EUC_MS_2239 | transmitted by CHN | sativa | sativa | CULTIVATED | East Asia | EASIA | TRUE |
| EUC_MS_224 | ITA | sativa | sativa | CULTIVATED | Southern & Eastern Europe | SEEUR | TRUE |
| EUC_MS_2240 | transmitted by CHN | sativa | sativa | CULTIVATED | Southern & Eastern Europe | SEEUR | TRUE |
| EUC_MS_225 | ITA | sativa | sativa | CULTIVATED | Southern & Eastern Europe | SEEUR | TRUE |
| EUC_MS_226 | ITA | sativa | sativa | CULTIVATED | Southern & Eastern Europe | SEEUR | TRUE |
| EUC_MS_227 | ITA | sativa | sativa | CULTIVATED | Southern & Eastern Europe | SEEUR | TRUE |
| EUC_MS_228 | FRA | sativa | sativa | CULTIVATED | Southern & Eastern Europe | SEEUR | FALSE |
| EUC_MS_229 | ITA | sativa | sativa | LANDRACE | Southern & Eastern Europe | SEEUR | TRUE |
| EUC_MS_230 | ITA | sativa | sativa | LANDRACE | Southern & Eastern Europe | SEEUR | TRUE |
| EUC_MS_231 | ITA | sativa | sativa | LANDRACE | Southern & Eastern Europe | SEEUR | TRUE |
| EUC_MS_232 | ITA | sativa | sativa | LANDRACE | Southern & Eastern Europe | SEEUR | TRUE |
| EUC_MS_233 | ITA | sativa | sativa | LANDRACE | Southern & Eastern Europe | SEEUR | TRUE |
| EUC_MS_234 | ITA | sativa | sativa | LANDRACE | Southern & Eastern Europe | SEEUR | TRUE |
| EUC_MS_235 | ITA | sativa | sativa | LANDRACE | Southern & Eastern Europe | SEEUR | TRUE |
| EUC_MS_236 | ITA | sativa | sativa | LANDRACE | Central Asia & Near East | CANEA | TRUE |
| EUC_MS_237 | ITA | sativa | sativa | LANDRACE | Southern & Eastern Europe | SEEUR | TRUE |
| EUC_MS_238 | ITA | sativa | sativa | CULTIVATED | Southern & Eastern Europe | SEEUR | TRUE |
| EUC_MS_239 | ITA | sativa | sativa | CULTIVATED | Southern & Eastern Europe | SEEUR | TRUE |
| EUC_MS_240 | ITA | sativa | sativa | LANDRACE | Southern & Eastern Europe | SEEUR | TRUE |
| EUC_MS_241 | ITA | sativa | sativa | CULTIVATED | South Asia & Middle East | SAMEA | TRUE |
| EUC_MS_243 | ITA | sativa | sativa | CULTIVATED | Western & Central Europe | WCEUR | TRUE |
| EUC_MS_244 | ESP | sativa | sativa | LANDRACE | Southern & Eastern Europe | SEEUR | TRUE |
| EUC_MS_245 | USA | sativa | sativa | CULTIVATED | Southern & Eastern Europe | SEEUR | TRUE |
| EUC_MS_246 | USA | sativa | sativa | CULTIVATED | Western & Central Europe | WCEUR | TRUE |
| EUC_MS_247 | USA | sativa | sativa | CULTIVATED | North America | NAMER | TRUE |
| EUC_MS_248 | USA | sativa | sativa | CULTIVATED | North America | NAMER | TRUE |
| EUC_MS_249 | USA | sativa | sativa | CULTIVATED | North America | NAMER | TRUE |
| EUC_MS_250 | USA | sativa | sativa | CULTIVATED | North America | NAMER | TRUE |
| EUC_MS_251 | USA | sativa | sativa | CULTIVATED | North America | NAMER | TRUE |
| EUC_MS_253 | USA | sativa | sativa | CULTIVATED | North America | NAMER | TRUE |
| EUC_MS_254 | USA | sativa | sativa | CULTIVATED | North America | NAMER | TRUE |
| EUC_MS_255 | USA | sativa | sativa | CULTIVATED | North America | NAMER | TRUE |
| EUC_MS_256 | USA | sativa | sativa | CULTIVATED | North America | NAMER | TRUE |
| EUC_MS_258 | USA | sativa | sativa | CULTIVATED | North America | NAMER | TRUE |

| code | country | taxon_passport | taxon_dapc | status | cluster | cluster_short | high_confidence |
|---|---|---|---|---|---|---|---|
| EUC_MS_2581 | POL | sativa | sativa | CULTIVATED | Western & Central Europe | WCEUR | TRUE |
| EUC_MS_2582 | JPN | sativa | sativa | CULTIVATED | Southern & Eastern Europe | SEEUR | TRUE |
| EUC_MS_2583 | JPN | sativa | sativa | CULTIVATED | Scandinavia | SCAND | TRUE |
| EUC_MS_2584 | EGY | sativa | sativa | CULTIVATED | South Asia & Middle East | SAMEA | TRUE |
| EUC_MS_2586 | UKR | sativa | falcata | WILD | Central Asia II | CASIA2 | FALSE |
| EUC_MS_2587 | FRA | sativa | falcata | WILD | Europe | EUROP | TRUE |
| EUC_MS_2588 | HUN | sativa | sativa | CULTIVATED | Southern & Eastern Europe | SEEUR | TRUE |
| EUC_MS_2589 | IND | sativa | sativa | WILD | South Asia & Arabian Peninsula | SAARA | TRUE |
| EUC_MS_259 | USA | sativa | sativa | CULTIVATED | North America | NAMER | TRUE |
| EUC_MS_2590 | IND | sativa | sativa | WILD | South Asia & Arabian Peninsula | SAARA | TRUE |
| EUC_MS_2591 | PAK | sativa | sativa | WILD | South Asia & Arabian Peninsula | SAARA | TRUE |
| EUC_MS_2592 | IRN | sativa | sativa | WILD | South Asia & Arabian Peninsula | SAARA | TRUE |
| EUC_MS_2593 | PAK | sativa | sativa | WILD | South Asia & Arabian Peninsula | SAARA | TRUE |
| EUC_MS_2594 | OMN | sativa | sativa | WILD | South Asia & Arabian Peninsula | SAARA | TRUE |
| EUC_MS_2595 | SAU | sativa | sativa | WILD | South Asia & Arabian Peninsula | SAARA | TRUE |
| EUC_MS_2596 | POL | sativa | sativa | CULTIVATED | Western & Central Europe | WCEUR | TRUE |
| EUC_MS_2597 | ESP | sativa | sativa | CULTIVATED | South America | SAMER | TRUE |
| EUC_MS_2598 | ITA | sativa | sativa | LANDRACE | Southern & Eastern Europe | SEEUR | TRUE |
| EUC_MS_2599 | ITA | sativa | sativa | LANDRACE | Southern & Eastern Europe | SEEUR | TRUE |
| EUC_MS_260 | USA | sativa | sativa | CULTIVATED | North America | NAMER | TRUE |
| EUC_MS_2600 | ITA | sativa | sativa | LANDRACE | Southern & Eastern Europe | SEEUR | TRUE |
| EUC_MS_2601 | ITA | sativa | sativa | LANDRACE | Southern & Eastern Europe | SEEUR | TRUE |
| EUC_MS_2602 | ITA | sativa | sativa | LANDRACE | Southern & Eastern Europe | SEEUR | TRUE |
| EUC_MS_2603 | ITA | sativa | sativa | LANDRACE | Southern & Eastern Europe | SEEUR | TRUE |
| EUC_MS_2604 | ITA | sativa | sativa | LANDRACE | Southern & Eastern Europe | SEEUR | TRUE |
| EUC_MS_2605 | ITA | sativa | sativa | LANDRACE | Southern & Eastern Europe | SEEUR | TRUE |
| EUC_MS_2606 | ITA | sativa | sativa | LANDRACE | Southern & Eastern Europe | SEEUR | TRUE |
| EUC_MS_2607 | ITA | sativa | sativa | LANDRACE | Southern & Eastern Europe | SEEUR | TRUE |
| EUC_MS_2608 | ITA | sativa | sativa | LANDRACE | Southern & Eastern Europe | SEEUR | TRUE |
| EUC_MS_261 | USA | sativa | sativa | CULTIVATED | North America | NAMER | TRUE |
| EUC_MS_262 | USA | sativa | sativa | CULTIVATED | North America | NAMER | TRUE |
| EUC_MS_263 | USA | sativa | sativa | CULTIVATED | North America | NAMER | TRUE |
| EUC_MS_264 | USA | sativa | sativa | CULTIVATED | North America | NAMER | TRUE |
| EUC_MS_265 | USA | sativa | sativa | CULTIVATED | North America | NAMER | TRUE |
| EUC_MS_266 | USA | sativa | sativa | CULTIVATED | North America | NAMER | TRUE |

| code | country | taxon_passport | taxon_dapc | status | cluster | cluster_short | high_confidence |
|---|---|---|---|---|---|---|---|
| EUC_MS_267 | USA | sativa | sativa | CULTIVATED | North America | NAMER | TRUE |
| EUC_MS_268 | USA | sativa | sativa | CULTIVATED | South Asia & Middle East | SAMEA | TRUE |
| EUC_MS_269 | USA | sativa | sativa | CULTIVATED | North America | NAMER | TRUE |
| EUC_MS_270 | USA | sativa | sativa | CULTIVATED | North America | NAMER | TRUE |
| EUC_MS_272 | USA | sativa | sativa | CULTIVATED | North America | NAMER | TRUE |
| EUC_MS_273 | USA | sativa | sativa | CULTIVATED | South Asia & Middle East | SAMEA | TRUE |
| EUC_MS_274 | USA | sativa | sativa | CULTIVATED | South Asia & Middle East | SAMEA | TRUE |
| EUC_MS_275 | USA | sativa | sativa | CULTIVATED | North America | NAMER | TRUE |
| EUC_MS_276 | USA | sativa | sativa | CULTIVATED | North America | NAMER | TRUE |
| EUC_MS_277 | USA | sativa | sativa | CULTIVATED | South Asia & Middle East | SAMEA | TRUE |
| EUC_MS_278 | USA | sativa | sativa | CULTIVATED | North America | NAMER | TRUE |
| EUC_MS_279 | FRA | sativa | sativa | CULTIVATED | Western & Central Europe | WCEUR | TRUE |
| EUC_MS_280 | DEU | sativa | sativa | CULTIVATED | Western & Central Europe | WCEUR | TRUE |
| EUC_MS_281 | DEU | sativa | sativa | CULTIVATED | Western & Central Europe | WCEUR | TRUE |
| EUC_MS_282 | DEU | sativa | sativa | CULTIVATED | Western & Central Europe | WCEUR | TRUE |
| EUC_MS_283 | DEU | sativa | sativa | CULTIVATED | Western & Central Europe | WCEUR | TRUE |
| EUC_MS_284 | CHN | sativa | sativa | CULTIVATED | East Asia | EASIA | TRUE |
| EUC_MS_285 | CHN | sativa | sativa | CULTIVATED | East Asia | EASIA | TRUE |
| EUC_MS_286 | CHN | sativa | sativa | CULTIVATED | East Asia | EASIA | TRUE |
| EUC_MS_287 | CHN | sativa | sativa | CULTIVATED | East Asia | EASIA | TRUE |
| EUC_MS_288 | CHN | sativa | sativa | CULTIVATED | East Asia | EASIA | TRUE |
| EUC_MS_289 | CHN | sativa | sativa | CULTIVATED | East Asia | EASIA | TRUE |
| EUC_MS_290 | CHN | sativa | sativa | CULTIVATED | East Asia | EASIA | TRUE |
| EUC_MS_291 | CHN | sativa | sativa | CULTIVATED | East Asia | EASIA | TRUE |
| EUC_MS_292 | CHN | sativa | sativa | CULTIVATED | East Asia | EASIA | TRUE |
| EUC_MS_293 | CHN | sativa | sativa | CULTIVATED | North America | NAMER | TRUE |
| EUC_MS_294 | CHN | sativa | sativa | CULTIVATED | South Asia & Middle East | SAMEA | TRUE |
| EUC_MS_295 | CHN | sativa | sativa | CULTIVATED | East Asia | EASIA | TRUE |
| EUC_MS_296 | CHN | sativa | sativa | CULTIVATED | East Asia | EASIA | TRUE |
| EUC_MS_297 | CHN | sativa | sativa | CULTIVATED | East Asia | EASIA | TRUE |
| EUC_MS_298 | CHN | sativa | sativa | CULTIVATED | East Asia | EASIA | TRUE |
| EUC_MS_299 | CHN | sativa | sativa | CULTIVATED | East Asia | EASIA | TRUE |
| EUC_MS_300 | CHN | sativa | sativa | CULTIVATED | East Asia | EASIA | TRUE |
| EUC_MS_301 | URY | sativa | sativa | CULTIVATED | Southern & Eastern Europe | SEEUR | TRUE |
| EUC_MS_302 | URY | sativa | sativa | CULTIVATED | Southern & Eastern Europe | SEEUR | TRUE |

| code | country | taxon_passport | taxon_dapc | status | cluster | cluster_short | high_confidence |
|---|---|---|---|---|---|---|---|
| EUC_MS_303 | ARG | sativa | sativa | CULTIVATED | South Asia & Middle East | SAMEA | FALSE |
| EUC_MS_304 | ARG | sativa | sativa | CULTIVATED | Southern & Eastern Europe | SEEUR | TRUE |
| EUC_MS_305 | ARG | sativa | sativa | CULTIVATED | Southern & Eastern Europe | SEEUR | TRUE |
| EUC_MS_306 | ARG | sativa | sativa | CULTIVATED | Southern & Eastern Europe | SEEUR | TRUE |
| EUC_MS_307 | ARG | sativa | sativa | CULTIVATED | Southern & Eastern Europe | SEEUR | TRUE |
| EUC_MS_311 | ARG | sativa | sativa | CULTIVATED | South Asia & Middle East | SAMEA | TRUE |
| EUC_MS_313 | ARG | sativa | sativa | CULTIVATED | North America | NAMER | TRUE |
| EUC_MS_314 | FRA | sativa | sativa | CULTIVATED | North America | NAMER | TRUE |
| EUC_MS_315 | FRA | sativa | sativa | CULTIVATED | North America | NAMER | FALSE |
| EUC_MS_316 | HUN | sativa | sativa | CULTIVATED | Southern & Eastern Europe | SEEUR | FALSE |
| EUC_MS_317 | FRA | sativa | sativa | CULTIVATED | Western & Central Europe | WCEUR | TRUE |
| EUC_MS_318 | FRA | sativa | sativa | CULTIVATED | Western & Central Europe | WCEUR | TRUE |
| EUC_MS_319 | FRA | sativa | sativa | CULTIVATED | Western & Central Europe | WCEUR | TRUE |
| EUC_MS_320 | FRA | sativa | sativa | CULTIVATED | Western & Central Europe | WCEUR | TRUE |
| EUC_MS_321 | FRA | sativa | sativa | CULTIVATED | Western & Central Europe | WCEUR | TRUE |
| EUC_MS_322 | CAN | sativa | sativa | CULTIVATED | Western & Central Europe | WCEUR | TRUE |
| EUC_MS_323 | HUN | sativa | sativa | CULTIVATED | Southern & Eastern Europe | SEEUR | FALSE |
| EUC_MS_324 | USA | sativa | sativa | CULTIVATED | North America | NAMER | TRUE |
| EUC_MS_325 | ESP | sativa | sativa | LANDRACE | Southern & Eastern Europe | SEEUR | FALSE |
| EUC_MS_326 | JPN | sativa | sativa | CULTIVATED | South Asia & Middle East | SAMEA | TRUE |
| EUC_MS_327 | BRA | sativa | sativa | CULTIVATED | Southern & Eastern Europe | SEEUR | TRUE |
| EUC_MS_328 | FRA | sativa | sativa | CULTIVATED | Southern & Eastern Europe | SEEUR | TRUE |
| EUC_MS_329 | FRA | sativa | sativa | CULTIVATED | Southern & Eastern Europe | SEEUR | TRUE |
| EUC_MS_330 | FRA | sativa | sativa | CULTIVATED | Southern & Eastern Europe | SEEUR | FALSE |
| EUC_MS_331 | FRA | sativa | sativa | CULTIVATED | Western & Central Europe | WCEUR | TRUE |
| EUC_MS_332 | FRA | sativa | sativa | CULTIVATED | Western & Central Europe | WCEUR | TRUE |
| EUC_MS_333 | FRA | sativa | sativa | CULTIVATED | Western & Central Europe | WCEUR | TRUE |
| EUC_MS_334 | FRA | sativa | sativa | CULTIVATED | Western & Central Europe | WCEUR | TRUE |
| EUC_MS_335 | FRA | sativa | sativa | CULTIVATED | Western & Central Europe | WCEUR | TRUE |
| EUC_MS_336 | FRA | sativa | sativa | CULTIVATED | Western & Central Europe | WCEUR | TRUE |
| EUC_MS_337 | FRA | sativa | sativa | CULTIVATED | Southern & Eastern Europe | SEEUR | TRUE |
| EUC_MS_338 | USA | sativa | sativa | CULTIVATED | Southern & Eastern Europe | SEEUR | TRUE |
| EUC_MS_339 | FRA | sativa | sativa | CULTIVATED | South Asia & Middle East | SAMEA | TRUE |
| EUC_MS_340 | FRA | sativa | sativa | CULTIVATED | Southern & Eastern Europe | SEEUR | TRUE |
| EUC_MS_341 | USA | sativa | sativa | CULTIVATED | North America | NAMER | TRUE |

| code | country | taxon_passport | taxon_dapc | status | cluster | cluster_short | high_confidence |
|---|---|---|---|---|---|---|---|
| EUC_MS_342 | DNK | sativa | sativa | CULTIVATED | North America | NAMER | TRUE |
| EUC_MS_343 | ROU | sativa | sativa | CULTIVATED | Southern & Eastern Europe | SEEUR | FALSE |
| EUC_MS_344 | ROU | sativa | sativa | CULTIVATED | Southern & Eastern Europe | SEEUR | TRUE |
| EUC_MS_345 | POL | sativa | sativa | CULTIVATED | Western & Central Europe | WCEUR | TRUE |
| EUC_MS_347 | DEU | sativa | sativa | CULTIVATED | Western & Central Europe | WCEUR | TRUE |
| EUC_MS_348 | DEU | sativa | sativa | CULTIVATED | Western & Central Europe | WCEUR | TRUE |
| EUC_MS_349 | DEU | sativa | sativa | CULTIVATED | Western & Central Europe | WCEUR | TRUE |
| EUC_MS_350 | HUN | sativa | sativa | CULTIVATED | Southern & Eastern Europe | SEEUR | TRUE |
| EUC_MS_351 | HUN | sativa | sativa | CULTIVATED | Southern & Eastern Europe | SEEUR | TRUE |
| EUC_MS_352 | HUN | sativa | sativa | CULTIVATED | Southern & Eastern Europe | SEEUR | TRUE |
| EUC_MS_354 | TUR | sativa | sativa | LANDRACE | Central Asia & Near East | CANEA | TRUE |
| EUC_MS_355 | GRC | sativa | sativa | CULTIVATED | South Asia & Middle East | SAMEA | TRUE |
| EUC_MS_356 | GRC | sativa | sativa | CULTIVATED | Southern & Eastern Europe | SEEUR | TRUE |
| EUC_MS_357 | FRA | sativa | sativa | CULTIVATED | Southern & Eastern Europe | SEEUR | TRUE |
| EUC_MS_358 | FRA | sativa | sativa | CULTIVATED | Western & Central Europe | WCEUR | TRUE |
| EUC_MS_359 | FRA | sativa | sativa | CULTIVATED | Western & Central Europe | WCEUR | TRUE |
| EUC_MS_360 | FRA | sativa | sativa | CULTIVATED | Western & Central Europe | WCEUR | TRUE |
| EUC_MS_361 | FRA | sativa | sativa | CULTIVATED | Western & Central Europe | WCEUR | TRUE |
| EUC_MS_363 | FRA | sativa | sativa | CULTIVATED | Western & Central Europe | WCEUR | TRUE |
| EUC_MS_364 | FRA | sativa | sativa | CULTIVATED | South Asia & Middle East | SAMEA | FALSE |
| EUC_MS_365 | FRA | sativa | sativa | CULTIVATED | Western & Central Europe | WCEUR | TRUE |
| EUC_MS_366 | ITA | sativa | sativa | CULTIVATED | Southern & Eastern Europe | SEEUR | TRUE |
| EUC_MS_367 | POL | sativa | sativa | CULTIVATED | Western & Central Europe | WCEUR | TRUE |
| EUC_MS_368 | FRA | sativa | sativa | CULTIVATED | North America | NAMER | TRUE |
| EUC_MS_369 | USA | sativa | sativa | CULTIVATED | North America | NAMER | TRUE |
| EUC_MS_370 | FRA | sativa | sativa | CULTIVATED | Western & Central Europe | WCEUR | TRUE |
| EUC_MS_371 | HUN | sativa | sativa | CULTIVATED | Western & Central Europe | WCEUR | TRUE |
| EUC_MS_372 | HUN | sativa | sativa | CULTIVATED | Southern & Eastern Europe | SEEUR | TRUE |
| EUC_MS_373 | ROU | sativa | sativa | CULTIVATED | North America | NAMER | TRUE |
| EUC_MS_374 | ROU | sativa | sativa | CULTIVATED | Western & Central Europe | WCEUR | FALSE |
| EUC_MS_375 | POL | sativa | sativa | CULTIVATED | Southern & Eastern Europe | SEEUR | TRUE |
| EUC_MS_378 | ROU | sativa | sativa | CULTIVATED | Southern & Eastern Europe | SEEUR | FALSE |
| EUC_MS_380 | DEU | sativa | sativa | CULTIVATED | Western & Central Europe | WCEUR | FALSE |
| EUC_MS_381 | DEU | sativa | sativa | CULTIVATED | Western & Central Europe | WCEUR | TRUE |
| EUC_MS_383 | USA | sativa | sativa | CULTIVATED | Southern & Eastern Europe | SEEUR | TRUE |

| code | country | taxon_passport | taxon_dapc | status | cluster | cluster_short | high_confidence |
|---|---|---|---|---|---|---|---|
| EUC_MS_384 | ISR | sativa | sativa | CULTIVATED | South Asia & Middle East | SAMEA | TRUE |
| EUC_MS_386 | FRA | sativa | sativa | CULTIVATED | Western & Central Europe | WCEUR | TRUE |
| EUC_MS_387 | POL | sativa | sativa | CULTIVATED | Western & Central Europe | WCEUR | FALSE |
| EUC_MS_388 | ITA | sativa | sativa | CULTIVATED | Southern & Eastern Europe | SEEUR | TRUE |
| EUC_MS_389 | DEU | sativa | sativa | CULTIVATED | Western & Central Europe | WCEUR | TRUE |
| EUC_MS_390 | NA | sativa | sativa | CULTIVATED | Western & Central Europe | WCEUR | TRUE |
| EUC_MS_391 | HUN | sativa | sativa | CULTIVATED | Southern & Eastern Europe | SEEUR | TRUE |
| EUC_MS_392 | ESP | sativa | sativa | CULTIVATED | Southern & Eastern Europe | SEEUR | TRUE |
| EUC_MS_393 | DEU | sativa | sativa | CULTIVATED | Western & Central Europe | WCEUR | FALSE |
| EUC_MS_394 | GBR | sativa | sativa | CULTIVATED | Western & Central Europe | WCEUR | TRUE |
| EUC_MS_395 | FRA | sativa | sativa | CULTIVATED | Western & Central Europe | WCEUR | TRUE |
| EUC_MS_396 | USA | sativa | sativa | CULTIVATED | South America | SAMER | TRUE |
| EUC_MS_397 | USA | sativa | sativa | CULTIVATED | Southern & Eastern Europe | SEEUR | TRUE |
| EUC_MS_398 | FRA | sativa | sativa | CULTIVATED | Western & Central Europe | WCEUR | TRUE |
| EUC_MS_399 | FRA | sativa | sativa | CULTIVATED | North America | NAMER | TRUE |
| EUC_MS_400 | FRA | sativa | sativa | CULTIVATED | South Asia & Middle East | SAMEA | TRUE |
| P01_EUC_MS_1022 | NA | sativa | falcata | CULTIVATED | Europe | EUROP | TRUE |
| P01_EUC_MS_1024 | NA | sativa | sativa | CULTIVATED | Central Asia & Near East | CANEA | TRUE |
| P01_EUC_MS_1025 | NA | sativa | sativa | CULTIVATED | Central Asia & Near East | CANEA | TRUE |
| P01_EUC_MS_1034 | NA | sativa | sativa | CULTIVATED | South Asia & Middle East | SAMEA | TRUE |
| P03_EUC_MS_1055 | NA | sativa | sativa | CULTIVATED | South Asia & Middle East | SAMEA | TRUE |
| P04_EUC_MS_1017 | NA | sativa | sativa | CULTIVATED | South Asia & Middle East | SAMEA | TRUE |
| P04_EUC_MS_1018 | NA | sativa | sativa | CULTIVATED | South Asia & Middle East | SAMEA | TRUE |
| P04_EUC_MS_1019 | NA | sativa | sativa | CULTIVATED | South Asia & Middle East | SAMEA | TRUE |
| P04_EUC_MS_1023 | NA | sativa | sativa | CULTIVATED | South Asia & Middle East | SAMEA | TRUE |
| P04_EUC_MS_1033 | NA | sativa | sativa | CULTIVATED | South Asia & Middle East | SAMEA | TRUE |
| P04_EUC_MS_1034 | NA | sativa | sativa | CULTIVATED | South America | SAMER | TRUE |
| P04_EUC_MS_1035 | NA | sativa | sativa | CULTIVATED | South Asia & Middle East | SAMEA | TRUE |
| P04_EUC_MS_1036 | NA | sativa | sativa | CULTIVATED | South Asia & Middle East | SAMEA | TRUE |
| P04_EUC_MS_1037 | NA | sativa | sativa | CULTIVATED | South Asia & Middle East | SAMEA | FALSE |
| P04_EUC_MS_1038 | NA | sativa | sativa | CULTIVATED | South Asia & Middle East | SAMEA | TRUE |
| P04_EUC_MS_1039 | NA | sativa | sativa | CULTIVATED | South Asia & Middle East | SAMEA | TRUE |
| P04_EUC_MS_1040 | NA | sativa | sativa | CULTIVATED | South Asia & Middle East | SAMEA | TRUE |
| P04_EUC_MS_1057 | NA | sativa | sativa | CULTIVATED | South Asia & Middle East | SAMEA | TRUE |
| P04_EUC_MS_1058 | NA | sativa | sativa | CULTIVATED | South Asia & Middle East | SAMEA | TRUE |

| code | country | taxon_passport | taxon_dapc | status | cluster | cluster_short | high_confidence |
|---|---|---|---|---|---|---|---|
| P04_EUC_MS_1059 | NA | sativa | sativa | CULTIVATED | South Asia & Middle East | SAMEA | TRUE |
| P04_EUC_MS_1060 | NA | sativa | sativa | CULTIVATED | South Asia & Middle East | SAMEA | TRUE |
| P04_EUC_MS_1061 | NA | sativa | sativa | CULTIVATED | South Asia & Middle East | SAMEA | TRUE |
| P04_EUC_MS_1062 | NA | sativa | sativa | CULTIVATED | South Asia & Middle East | SAMEA | TRUE |
| P04_EUC_MS_1063 | NA | sativa | sativa | CULTIVATED | South Asia & Middle East | SAMEA | TRUE |
| P04_EUC_MS_1064 | NA | sativa | sativa | CULTIVATED | South Asia & Middle East | SAMEA | TRUE |
| P06_EUC_MS_1026 | NA | sativa | sativa | CULTIVATED | Central Asia & Near East | CANEA | TRUE |
| P06_EUC_MS_1027 | NA | sativa | sativa | CULTIVATED | Central Asia & Near East | CANEA | TRUE |
| P06_EUC_MS_1029 | NA | sativa | sativa | CULTIVATED | South Asia & Middle East | SAMEA | TRUE |
| P06_EUC_MS_1030 | NA | sativa | sativa | CULTIVATED | Western & Central Europe | WCEUR | FALSE |
| P06_EUC_MS_1031 | NA | sativa | sativa | CULTIVATED | South Asia & Middle East | SAMEA | TRUE |
| P06_EUC_MS_1032 | NA | sativa | sativa | CULTIVATED | South Asia & Middle East | SAMEA | TRUE |
| P06_EUC_MS_1033 | NA | sativa | sativa | CULTIVATED | South Asia & Middle East | SAMEA | FALSE |
| P08_EUC_MS_1026 | NA | sativa | sativa | CULTIVATED | South Asia & Middle East | SAMEA | TRUE |
| P08_EUC_MS_1027 | NA | sativa | sativa | CULTIVATED | South Asia & Middle East | SAMEA | TRUE |
| P08_EUC_MS_1030 | NA | sativa | sativa | CULTIVATED | South Asia & Middle East | SAMEA | TRUE |
| P08_EUC_MS_1031 | NA | sativa | sativa | CULTIVATED | South Asia & Middle East | SAMEA | TRUE |
| P08_EUC_MS_1032 | NA | sativa | sativa | CULTIVATED | South Asia & Middle East | SAMEA | TRUE |
| P08_EUC_MS_1041 | NA | sativa | sativa | CULTIVATED | South Asia & Middle East | SAMEA | TRUE |
| P08_EUC_MS_1042 | NA | sativa | sativa | CULTIVATED | South Asia & Middle East | SAMEA | TRUE |
| P08_EUC_MS_1043 | NA | sativa | sativa | CULTIVATED | South Asia & Middle East | SAMEA | TRUE |
| P08_EUC_MS_1044 | NA | sativa | sativa | CULTIVATED | South Asia & Middle East | SAMEA | TRUE |
| P08_EUC_MS_1045 | NA | sativa | sativa | CULTIVATED | South Asia & Middle East | SAMEA | TRUE |
| P08_EUC_MS_1046 | NA | sativa | sativa | CULTIVATED | South Asia & Middle East | SAMEA | FALSE |
| P08_EUC_MS_1047 | NA | sativa | sativa | CULTIVATED | South Asia & Middle East | SAMEA | TRUE |
| P08_EUC_MS_1048 | NA | sativa | sativa | CULTIVATED | South Asia & Middle East | SAMEA | TRUE |
| P09_EUC_MS_1065 | NA | sativa | sativa | CULTIVATED | Western & Central Europe | WCEUR | TRUE |
| P09_EUC_MS_1066 | NA | sativa | sativa | CULTIVATED | Western & Central Europe | WCEUR | TRUE |
| P09_EUC_MS_1067 | FRA | sativa | sativa | CULTIVATED | Western & Central Europe | WCEUR | TRUE |
| P10_EUC_MS_1049 | NA | sativa | sativa | CULTIVATED | South Asia & Middle East | SAMEA | TRUE |
| P10_EUC_MS_1050 | NA | sativa | sativa | CULTIVATED | South Asia & Middle East | SAMEA | TRUE |
| P10_EUC_MS_1051 | NA | sativa | sativa | CULTIVATED | South Asia & Middle East | SAMEA | TRUE |
| P10_EUC_MS_1052 | NA | sativa | sativa | CULTIVATED | South Asia & Middle East | SAMEA | TRUE |
| P10_EUC_MS_1053 | NA | sativa | sativa | CULTIVATED | South Asia & Middle East | SAMEA | TRUE |
| P10_EUC_MS_1054 | NA | sativa | sativa | CULTIVATED | South Asia & Middle East | SAMEA | TRUE |

| code | country | taxon_passport | taxon_dapc | status | cluster | cluster_short | high_confidence |
| --- | --- | --- | --- | --- | --- | --- | --- |
| P10_EUC_MS_1055 | NA | sativa | sativa | CULTIVATED | South Asia & Middle East | SAMEA | TRUE |
| P10_EUC_MS_1056 | NA | sativa | sativa | CULTIVATED | South Asia & Middle East | SAMEA | TRUE |

**Supplementary Table 6 | Pairwise $F_{ST}$ matrix among the 21 genetic clusters.** Cell shading (white to grey) indicates increasing genetic differentiation. Cluster abbreviations are as in **Figure 2**.

| | | ***caerulea*** | | ***sativa* (cultivated)** | | | | | | | | ***falcata*** | | | | ***varia*** | | | ***sativa* (wild)** | | | |
|---|---|---|---|---|---|---|---|---|---|---|---|---|---|---|---|---|---|---|---|---|---|---|
| | | CASIA | CAUAN | CANEA | EASIA | NAMER | SAMEA | SAMER | SCAND | SEEUR | WCEUR | CASIA1 | CASIA2 | EUROP | NEURA | CASIA1 | CASIA2 | CAUCA | CAUME | IRTUR | SAARA | SPAIN |
| ***caerulea*** | CASIA | 0.000 | 0.054 | 0.074 | 0.081 | 0.089 | 0.084 | 0.093 | 0.097 | 0.084 | 0.090 | 0.269 | 0.161 | 0.216 | 0.341 | 0.132 | 0.166 | 0.161 | 0.079 | 0.074 | 0.093 | 0.077 |
| | CAUAN | 0.054 | 0.000 | 0.041 | 0.045 | 0.056 | 0.053 | 0.061 | 0.064 | 0.052 | 0.057 | 0.224 | 0.122 | 0.177 | 0.279 | 0.085 | 0.109 | 0.104 | 0.045 | 0.039 | 0.060 | 0.043 |
| ***sativa* (cultivated)** | CANEA | 0.074 | 0.041 | 0.000 | 0.014 | 0.016 | 0.008 | 0.017 | 0.028 | 0.012 | 0.020 | 0.214 | 0.104 | 0.153 | 0.262 | 0.075 | 0.123 | 0.102 | 0.008 | 0.002 | 0.011 | 0.012 |
| | EASIA | 0.081 | 0.045 | 0.014 | 0.000 | 0.018 | 0.022 | 0.031 | 0.022 | 0.018 | 0.022 | 0.162 | 0.065 | 0.112 | 0.215 | 0.046 | 0.091 | 0.076 | 0.013 | 0.013 | 0.030 | 0.017 |
| | NAMER | 0.089 | 0.056 | 0.016 | 0.018 | 0.000 | 0.012 | 0.018 | 0.011 | 0.005 | 0.006 | 0.179 | 0.081 | 0.116 | 0.225 | 0.061 | 0.105 | 0.089 | 0.008 | 0.019 | 0.023 | 0.020 |
| | SAMEA | 0.084 | 0.053 | 0.008 | 0.022 | 0.012 | 0.000 | 0.010 | 0.026 | 0.008 | 0.015 | 0.223 | 0.113 | 0.159 | 0.269 | 0.085 | 0.133 | 0.114 | 0.007 | 0.011 | 0.004 | 0.019 |
| | SAMER | 0.093 | 0.061 | 0.017 | 0.031 | 0.018 | 0.010 | 0.000 | 0.029 | 0.011 | 0.018 | 0.239 | 0.127 | 0.172 | 0.285 | 0.097 | 0.146 | 0.127 | 0.011 | 0.020 | 0.017 | 0.025 |
| | SCAND | 0.097 | 0.064 | 0.028 | 0.022 | 0.011 | 0.026 | 0.029 | 0.000 | 0.011 | 0.011 | 0.149 | 0.062 | 0.089 | 0.197 | 0.047 | 0.088 | 0.076 | 0.013 | 0.029 | 0.037 | 0.025 |
| | SEEUR | 0.084 | 0.052 | 0.012 | 0.018 | 0.005 | 0.008 | 0.011 | 0.011 | 0.000 | 0.004 | 0.191 | 0.090 | 0.126 | 0.236 | 0.067 | 0.111 | 0.095 | 0.003 | 0.015 | 0.018 | 0.016 |
| | WCEUR | 0.090 | 0.057 | 0.020 | 0.022 | 0.006 | 0.015 | 0.018 | 0.011 | 0.004 | 0.000 | 0.185 | 0.088 | 0.120 | 0.229 | 0.066 | 0.109 | 0.093 | 0.008 | 0.022 | 0.026 | 0.021 |
| ***falcata*** | CASIA1 | 0.269 | 0.224 | 0.214 | 0.162 | 0.179 | 0.223 | 0.239 | 0.149 | 0.191 | 0.185 | 0.000 | 0.037 | 0.051 | 0.065 | 0.063 | 0.085 | 0.104 | 0.186 | 0.210 | 0.241 | 0.193 |
| | CASIA2 | 0.161 | 0.122 | 0.104 | 0.065 | 0.081 | 0.113 | 0.127 | 0.062 | 0.090 | 0.088 | 0.037 | 0.000 | 0.034 | 0.087 | 0.018 | 0.049 | 0.050 | 0.083 | 0.100 | 0.126 | 0.091 |
| | EUROP | 0.216 | 0.177 | 0.153 | 0.112 | 0.116 | 0.159 | 0.172 | 0.089 | 0.126 | 0.120 | 0.051 | 0.034 | 0.000 | 0.113 | 0.055 | 0.088 | 0.091 | 0.124 | 0.150 | 0.177 | 0.133 |
| | NEURA | 0.341 | 0.279 | 0.262 | 0.215 | 0.225 | 0.269 | 0.285 | 0.197 | 0.236 | 0.229 | 0.065 | 0.087 | 0.113 | 0.000 | 0.123 | 0.129 | 0.122 | 0.233 | 0.260 | 0.292 | 0.241 |
| ***varia*** | CASIA1 | 0.132 | 0.085 | 0.075 | 0.046 | 0.061 | 0.085 | 0.097 | 0.047 | 0.067 | 0.066 | 0.063 | 0.018 | 0.055 | 0.123 | 0.000 | 0.038 | 0.047 | 0.059 | 0.072 | 0.097 | 0.066 |
| | CASIA2 | 0.166 | 0.109 | 0.123 | 0.091 | 0.105 | 0.133 | 0.146 | 0.088 | 0.111 | 0.109 | 0.085 | 0.049 | 0.088 | 0.129 | 0.038 | 0.000 | 0.067 | 0.104 | 0.119 | 0.148 | 0.109 |
| | CAUCA | 0.161 | 0.104 | 0.102 | 0.076 | 0.089 | 0.114 | 0.127 | 0.076 | 0.095 | 0.093 | 0.104 | 0.050 | 0.091 | 0.122 | 0.047 | 0.067 | 0.000 | 0.087 | 0.099 | 0.128 | 0.088 |
| ***sativa* (wild)** | CAUME | 0.079 | 0.045 | 0.008 | 0.013 | 0.008 | 0.007 | 0.011 | 0.013 | 0.003 | 0.008 | 0.186 | 0.083 | 0.124 | 0.233 | 0.059 | 0.104 | 0.087 | 0.000 | 0.009 | 0.015 | 0.011 |
| | IRTUR | 0.074 | 0.039 | 0.002 | 0.013 | 0.019 | 0.011 | 0.020 | 0.029 | 0.015 | 0.022 | 0.210 | 0.100 | 0.150 | 0.260 | 0.072 | 0.119 | 0.099 | 0.009 | 0.000 | 0.015 | 0.012 |
| | SAARA | 0.093 | 0.060 | 0.011 | 0.030 | 0.023 | 0.004 | 0.017 | 0.037 | 0.018 | 0.026 | 0.241 | 0.126 | 0.177 | 0.292 | 0.097 | 0.148 | 0.128 | 0.015 | 0.015 | 0.000 | 0.027 |
| | SPAIN | 0.077 | 0.043 | 0.012 | 0.017 | 0.020 | 0.019 | 0.025 | 0.025 | 0.016 | 0.021 | 0.193 | 0.091 | 0.133 | 0.241 | 0.066 | 0.109 | 0.088 | 0.011 | 0.012 | 0.027 | 0.000 |

**Supplementary Table 7 | Estimated affinity proportions of cultivated accessions to the four wild *sativa* clusters.** Original accession names and corresponding passport IDs are provided in **Supplementary Table 11**.

| code | cultivated_cluster_short | membership_probabilities_wild_cluster_short | | | |
|---|---|---|---|---|---|
| | | **CAUME** | **SPAIN** | **IRTUR** | **SAARA** |
| ENV_2025_03_0009 | CANEA | 0.9842 | 0.0000 | 0.0038 | 0.0120 |
| ENV_2025_04_0841 | CANEA | 0.4087 | 0.0000 | 0.5913 | 0.0001 |
| ENV_2025_04_0203 | CANEA | 0.0288 | 0.0000 | 0.9712 | 0.0000 |
| ENV_2025_04_0094 | CANEA | 0.7827 | 0.0000 | 0.1119 | 0.1055 |
| ENV_2025_04_0619 | CANEA | 0.0000 | 0.0000 | 1.0000 | 0.0000 |
| ENV_2025_04_0055 | CANEA | 0.0452 | 0.0000 | 0.9548 | 0.0000 |
| ENV_2025_04_0040 | CANEA | 0.0000 | 0.0000 | 0.0000 | 1.0000 |
| ENV_2025_04_0138 | CANEA | 0.0029 | 0.0000 | 0.9970 | 0.0001 |
| ENV_2025_04_0537 | CANEA | 0.9996 | 0.0004 | 0.0000 | 0.0000 |
| ENV_2025_04_0543 | CANEA | 0.0000 | 0.0000 | 1.0000 | 0.0000 |
| ENV_2025_04_0513 | CANEA | 0.0389 | 0.0000 | 0.9584 | 0.0027 |
| ENV_2025_04_0672 | CANEA | 0.0000 | 0.0000 | 1.0000 | 0.0000 |
| ENV_2025_04_0614 | CANEA | 0.0000 | 0.0000 | 1.0000 | 0.0000 |
| ENV_2025_04_0025 | CANEA | 0.0002 | 0.0000 | 0.9998 | 0.0000 |
| ENV_2025_04_0472 | CANEA | 0.0000 | 0.0000 | 1.0000 | 0.0000 |
| ENV_2025_04_0451 | CANEA | 0.0251 | 0.0000 | 0.9450 | 0.0300 |
| ENV_2025_04_0688 | CANEA | 0.0000 | 0.0000 | 0.9964 | 0.0036 |
| ENV_2025_04_0716 | CANEA | 0.0935 | 0.0000 | 0.8108 | 0.0957 |
| ENV_2025_04_0477 | CANEA | 0.0000 | 0.0000 | 0.0000 | 1.0000 |
| ENV_2025_04_0807 | CANEA | 0.0000 | 0.0000 | 1.0000 | 0.0000 |
| EUC_MS_163 | CANEA | 0.0000 | 0.0000 | 0.0000 | 1.0000 |
| EUC_MS_236 | CANEA | 0.0000 | 0.0000 | 0.9166 | 0.0834 |
| EUC_MS_354 | CANEA | 0.0000 | 0.0000 | 1.0000 | 0.0000 |
| P01_EUC_MS_1024 | CANEA | 0.0000 | 1.0000 | 0.0000 | 0.0000 |
| P01_EUC_MS_1025 | CANEA | 0.0000 | 1.0000 | 0.0000 | 0.0000 |
| P06_EUC_MS_1026 | CANEA | 0.0000 | 1.0000 | 0.0000 | 0.0000 |
| P06_EUC_MS_1027 | CANEA | 0.0000 | 1.0000 | 0.0000 | 0.0000 |
| ENV_2025_03_0334 | CANEA | 0.0000 | 0.0000 | 0.0002 | 0.9998 |
| ENV_2025_03_0138 | CANEA | 0.1449 | 0.0000 | 0.8551 | 0.0000 |
| ENV_2025_03_0525 | CANEA | 0.0000 | 0.0000 | 0.0000 | 1.0000 |
| ENV_2025_06_0033 | CANEA | 0.0000 | 0.0000 | 1.0000 | 0.0000 |
| ENV_2025_03_0428 | CANEA | 0.0000 | 0.0000 | 0.9943 | 0.0057 |
| ENV_2025_03_0429 | CANEA | 0.0000 | 0.0000 | 0.0000 | 1.0000 |
| ENV_2025_03_0432 | CANEA | 0.0000 | 0.0000 | 0.9960 | 0.0040 |
| ENV_2025_03_0321 | CANEA | 0.0000 | 0.0000 | 1.0000 | 0.0000 |
| ENV_2025_03_0322 | CANEA | 0.9148 | 0.0000 | 0.0852 | 0.0000 |
| ENV_2025_03_0323 | CANEA | 0.0000 | 0.0000 | 0.9983 | 0.0017 |
| ENV_2025_03_0325 | CANEA | 0.0000 | 0.0000 | 0.0000 | 1.0000 |
| ENV_2025_03_0327 | CANEA | 0.9967 | 0.0033 | 0.0000 | 0.0000 |
| ENV_2025_03_0328 | CANEA | 0.0000 | 1.0000 | 0.0000 | 0.0000 |
| ENV_2025_03_0130 | CANEA | 0.0000 | 0.0000 | 1.0000 | 0.0000 |
| ENV_2025_03_0131 | CANEA | 0.0000 | 0.0000 | 0.0593 | 0.9407 |
| ENV_2025_03_0132 | CANEA | 0.0000 | 0.0000 | 0.0000 | 1.0000 |
| ENV_2025_03_0133 | CANEA | 0.0000 | 0.0000 | 0.9986 | 0.0014 |
| ENV_2025_03_0134 | CANEA | 0.0000 | 0.0000 | 0.0000 | 1.0000 |
| ENV_2025_03_0135 | CANEA | 0.0000 | 0.0000 | 1.0000 | 0.0000 |
| ENV_2025_03_0033 | CANEA | 0.0000 | 0.0000 | 0.9994 | 0.0006 |
| ENV_2025_03_0034 | CANEA | 0.0000 | 0.0000 | 0.9999 | 0.0001 |
| ENV_2025_03_0035 | CANEA | 0.0000 | 0.0000 | 0.9946 | 0.0054 |

| code | cultivated_cluster_short | membership_probabilities_wild_cluster_short | | | |
|---|---|---|---|---|---|
| | | CAUME | SPAIN | IRTUR | SAARA |
| ENV_2025_03_0169 | CANEA | 0.0000 | 0.0000 | 1.0000 | 0.0000 |
| ENV_2025_03_0470 | CANEA | 0.0000 | 0.0000 | 1.0000 | 0.0000 |
| ENV_2025_03_0171 | CANEA | 0.0000 | 0.0000 | 1.0000 | 0.0000 |
| ENV_2025_03_0046 | CANEA | 0.0000 | 0.0000 | 1.0000 | 0.0000 |
| ENV_2025_03_0047 | CANEA | 0.0000 | 1.0000 | 0.0000 | 0.0000 |
| ENV_2025_03_0421 | CANEA | 0.9998 | 0.0000 | 0.0002 | 0.0000 |
| ENV_2025_03_0174 | CANEA | 0.0000 | 0.0000 | 1.0000 | 0.0000 |
| ENV_2025_03_0437 | CANEA | 0.0000 | 1.0000 | 0.0000 | 0.0000 |
| ENV_2025_06_0062 | CANEA | 0.0000 | 0.0000 | 1.0000 | 0.0000 |
| ENV_2025_06_0064 | CANEA | 0.0000 | 0.0000 | 1.0000 | 0.0000 |
| ENV_2025_03_0052 | CANEA | 0.0185 | 0.0000 | 0.9814 | 0.0001 |
| ENV_2025_03_0342 | CANEA | 0.0000 | 0.0000 | 1.0000 | 0.0000 |
| ENV_2025_03_0343 | CANEA | 0.0000 | 0.0000 | 1.0000 | 0.0000 |
| ENV_2025_03_0059 | CANEA | 0.0000 | 0.0000 | 1.0000 | 0.0000 |
| ENV_2025_03_0462 | CANEA | 0.0000 | 0.0000 | 1.0000 | 0.0000 |
| ENV_2025_03_0473 | CANEA | 0.0000 | 0.0000 | 0.9979 | 0.0021 |
| ENV_2025_03_0474 | CANEA | 0.0000 | 0.0000 | 1.0000 | 0.0000 |
| ENV_2025_03_0475 | CANEA | 0.0000 | 0.0000 | 1.0000 | 0.0000 |
| ENV_2025_03_0477 | CANEA | 0.0000 | 0.0000 | 1.0000 | 0.0000 |
| ENV_2025_03_0478 | CANEA | 0.0000 | 0.0000 | 1.0000 | 0.0000 |
| ENV_2025_03_0479 | CANEA | 0.0000 | 0.0000 | 0.9771 | 0.0229 |
| ENV_2025_03_0480 | CANEA | 0.0000 | 0.0000 | 1.0000 | 0.0000 |
| ENV_2025_03_0082 | CANEA | 0.0000 | 0.0000 | 1.0000 | 0.0000 |
| ENV_2025_03_0083 | CANEA | 0.0000 | 0.0000 | 0.9995 | 0.0005 |
| ENV_2025_03_0377 | CANEA | 0.8398 | 0.0000 | 0.1602 | 0.0000 |
| ENV_2025_03_0378 | CANEA | 0.9613 | 0.0000 | 0.0387 | 0.0000 |
| ENV_2025_03_0104 | EASIA | 0.0224 | 0.0000 | 0.9776 | 0.0000 |
| ENV_2025_03_0505 | EASIA | 0.9518 | 0.0000 | 0.0482 | 0.0000 |
| ENV_2025_03_0506 | EASIA | 0.7295 | 0.0000 | 0.2705 | 0.0000 |
| ENV_2025_03_0507 | EASIA | 1.0000 | 0.0000 | 0.0000 | 0.0000 |
| ENV_2025_03_0508 | EASIA | 0.9969 | 0.0000 | 0.0031 | 0.0000 |
| ENV_2025_03_0509 | EASIA | 0.0000 | 0.0000 | 1.0000 | 0.0000 |
| ENV_2025_03_0510 | EASIA | 0.9599 | 0.0000 | 0.0401 | 0.0000 |
| ENV_2025_04_0761 | EASIA | 0.5669 | 0.0000 | 0.4331 | 0.0000 |
| ENV_2025_04_0848 | EASIA | 0.0218 | 0.0000 | 0.9782 | 0.0000 |
| ENV_2025_04_0310 | EASIA | 0.0076 | 0.0000 | 0.9924 | 0.0000 |
| ENV_2025_04_0037 | EASIA | 0.1362 | 0.0000 | 0.8638 | 0.0000 |
| ENV_2025_04_0039 | EASIA | 0.9960 | 0.0000 | 0.0040 | 0.0000 |
| ENV_2025_04_0140 | EASIA | 0.9998 | 0.0000 | 0.0002 | 0.0000 |
| ENV_2025_04_0568 | EASIA | 0.5521 | 0.0000 | 0.4479 | 0.0000 |
| ENV_2025_04_0337 | EASIA | 0.0280 | 0.0000 | 0.9720 | 0.0000 |
| ENV_2025_04_0371 | EASIA | 0.9900 | 0.0000 | 0.0100 | 0.0000 |
| ENV_2025_04_0849 | EASIA | 0.0149 | 0.0000 | 0.9851 | 0.0000 |
| ENV_2025_04_0042 | EASIA | 0.9930 | 0.0000 | 0.0070 | 0.0000 |
| ENV_2025_04_0047 | EASIA | 0.3585 | 0.0000 | 0.6415 | 0.0000 |
| ENV_2025_04_0027 | EASIA | 0.0046 | 0.0000 | 0.9954 | 0.0000 |
| ENV_2025_04_0134 | EASIA | 0.9860 | 0.0000 | 0.0140 | 0.0000 |
| ENV_2025_04_0549 | EASIA | 0.0114 | 0.0000 | 0.9886 | 0.0000 |
| ENV_2025_04_0345 | EASIA | 0.6879 | 0.0000 | 0.3121 | 0.0000 |
| ENV_2025_04_0349 | EASIA | 0.0097 | 0.0000 | 0.9903 | 0.0000 |
| ENV_2025_04_0581 | EASIA | 0.2315 | 0.0000 | 0.7685 | 0.0000 |
| ENV_2025_04_0862 | EASIA | 0.7179 | 0.0000 | 0.2821 | 0.0000 |
| ENV_2025_04_0864 | EASIA | 0.9266 | 0.0000 | 0.0734 | 0.0000 |
| ENV_2025_04_0559 | EASIA | 0.0437 | 0.0000 | 0.9563 | 0.0000 |

| code | cultivated_cluster_short | membership_probabilities_wild_cluster_short | | | |
|---|---|---|---|---|---|
| | | **CAUME** | **SPAIN** | **IRTUR** | **SAARA** |
| EUC_MS_2223 | EASIA | 0.4464 | 0.0000 | 0.5536 | 0.0000 |
| EUC_MS_2225 | EASIA | 1.0000 | 0.0000 | 0.0000 | 0.0000 |
| EUC_MS_2226 | EASIA | 0.9412 | 0.0000 | 0.0588 | 0.0000 |
| EUC_MS_2228 | EASIA | 1.0000 | 0.0000 | 0.0000 | 0.0000 |
| EUC_MS_2229 | EASIA | 0.0313 | 0.0000 | 0.9687 | 0.0000 |
| EUC_MS_2237 | EASIA | 0.8494 | 0.0000 | 0.1506 | 0.0000 |
| EUC_MS_2239 | EASIA | 0.9869 | 0.0000 | 0.0131 | 0.0000 |
| EUC_MS_284 | EASIA | 0.0316 | 0.0000 | 0.9684 | 0.0000 |
| EUC_MS_285 | EASIA | 0.0312 | 0.0000 | 0.9688 | 0.0000 |
| EUC_MS_286 | EASIA | 0.0151 | 0.0000 | 0.9849 | 0.0000 |
| EUC_MS_287 | EASIA | 0.3139 | 0.0000 | 0.6861 | 0.0000 |
| EUC_MS_288 | EASIA | 0.7530 | 0.0000 | 0.2470 | 0.0000 |
| EUC_MS_289 | EASIA | 0.9993 | 0.0000 | 0.0007 | 0.0000 |
| EUC_MS_290 | EASIA | 0.8757 | 0.0000 | 0.1243 | 0.0000 |
| EUC_MS_291 | EASIA | 0.0288 | 0.0000 | 0.9712 | 0.0000 |
| EUC_MS_292 | EASIA | 0.9770 | 0.0000 | 0.0230 | 0.0000 |
| EUC_MS_295 | EASIA | 0.9992 | 0.0000 | 0.0008 | 0.0000 |
| EUC_MS_296 | EASIA | 0.8159 | 0.0000 | 0.1841 | 0.0000 |
| EUC_MS_297 | EASIA | 0.9822 | 0.0000 | 0.0178 | 0.0000 |
| EUC_MS_298 | EASIA | 0.4774 | 0.0000 | 0.5226 | 0.0000 |
| EUC_MS_299 | EASIA | 1.0000 | 0.0000 | 0.0000 | 0.0000 |
| EUC_MS_300 | EASIA | 0.2222 | 0.0000 | 0.7778 | 0.0000 |
| ENV_2025_03_0057 | EASIA | 0.0001 | 0.0000 | 0.9999 | 0.0000 |
| ENV_2025_03_0079 | EASIA | 0.0011 | 0.0000 | 0.9989 | 0.0000 |
| ENV_2025_03_0415 | SAMEA | 1.0000 | 0.0000 | 0.0000 | 0.0000 |
| ENV_2025_03_0184 | SAMEA | 0.0007 | 0.0000 | 0.0000 | 0.9993 |
| ENV_2025_03_0011 | SAMEA | 0.0000 | 0.0000 | 0.0000 | 1.0000 |
| ENV_2025_03_0013 | SAMEA | 0.0000 | 0.0000 | 0.0000 | 1.0000 |
| ENV_2025_06_0015 | SAMEA | 0.9911 | 0.0000 | 0.0000 | 0.0089 |
| ENV_2025_03_0483 | SAMEA | 1.0000 | 0.0000 | 0.0000 | 0.0000 |
| ENV_2025_03_0484 | SAMEA | 0.0288 | 0.0000 | 0.0002 | 0.9709 |
| ENV_2025_03_0004 | SAMEA | 0.0010 | 0.0000 | 0.0002 | 0.9987 |
| ENV_2025_03_0100 | SAMEA | 0.0000 | 0.0000 | 0.0000 | 1.0000 |
| ENV_2025_03_0103 | SAMEA | 0.9972 | 0.0000 | 0.0027 | 0.0000 |
| ENV_2025_06_0022 | SAMEA | 1.0000 | 0.0000 | 0.0000 | 0.0000 |
| ENV_2025_06_0023 | SAMEA | 1.0000 | 0.0000 | 0.0000 | 0.0000 |
| ENV_2025_06_0024 | SAMEA | 0.9985 | 0.0000 | 0.0001 | 0.0014 |
| ENV_2025_04_0018 | SAMEA | 0.0018 | 0.0000 | 0.0000 | 0.9982 |
| ENV_2025_04_0764 | SAMEA | 0.1819 | 0.0000 | 0.0003 | 0.8178 |
| ENV_2025_04_0842 | SAMEA | 0.0000 | 0.0000 | 0.0000 | 0.9999 |
| ENV_2025_04_0847 | SAMEA | 0.0000 | 0.0000 | 0.0000 | 1.0000 |
| ENV_2025_04_0403 | SAMEA | 0.0000 | 0.0000 | 0.0000 | 1.0000 |
| ENV_2025_04_0305 | SAMEA | 0.9993 | 0.0000 | 0.0006 | 0.0001 |
| ENV_2025_04_0307 | SAMEA | 0.9138 | 0.0000 | 0.0000 | 0.0861 |
| ENV_2025_04_0053 | SAMEA | 0.9998 | 0.0000 | 0.0000 | 0.0001 |
| ENV_2025_04_0056 | SAMEA | 0.0000 | 0.0000 | 0.0000 | 1.0000 |
| ENV_2025_04_0157 | SAMEA | 0.9871 | 0.0000 | 0.0000 | 0.0129 |
| ENV_2025_04_0160 | SAMEA | 0.1769 | 0.0000 | 0.0002 | 0.8229 |
| ENV_2025_04_0241 | SAMEA | 0.8924 | 0.0000 | 0.0002 | 0.1074 |
| ENV_2025_04_0243 | SAMEA | 0.9994 | 0.0000 | 0.0006 | 0.0000 |
| ENV_2025_04_0144 | SAMEA | 0.0000 | 0.0000 | 0.0000 | 1.0000 |
| ENV_2025_04_0244 | SAMEA | 0.0016 | 0.0000 | 0.0013 | 0.9971 |
| ENV_2025_04_0353 | SAMEA | 0.7117 | 0.0000 | 0.2880 | 0.0004 |
| ENV_2025_04_0360 | SAMEA | 0.9769 | 0.0000 | 0.0002 | 0.0229 |

| code | cultivated_cluster_short | membership_probabilities_wild_cluster_short | | | |
|---|---|---|---|---|---|
| | | **CAUME** | **SPAIN** | **IRTUR** | **SAARA** |
| ENV_2025_04_0370 | SAMEA | 0.0080 | 0.0000 | 0.0001 | 0.9919 |
| ENV_2025_04_0372 | SAMEA | 0.9656 | 0.0000 | 0.0006 | 0.0339 |
| ENV_2025_04_0375 | SAMEA | 0.0000 | 0.0000 | 0.0000 | 1.0000 |
| ENV_2025_04_0541 | SAMEA | 0.1968 | 0.0000 | 0.0000 | 0.8031 |
| ENV_2025_04_0758 | SAMEA | 0.6826 | 0.0000 | 0.0001 | 0.3173 |
| ENV_2025_04_0839 | SAMEA | 1.0000 | 0.0000 | 0.0000 | 0.0000 |
| ENV_2025_04_0376 | SAMEA | 0.0211 | 0.0000 | 0.0000 | 0.9789 |
| ENV_2025_04_0610 | SAMEA | 0.9212 | 0.0000 | 0.0000 | 0.0788 |
| ENV_2025_04_0615 | SAMEA | 1.0000 | 0.0000 | 0.0000 | 0.0000 |
| ENV_2025_04_0084 | SAMEA | 0.0566 | 0.0000 | 0.0002 | 0.9431 |
| ENV_2025_04_0044 | SAMEA | 0.9740 | 0.0000 | 0.0000 | 0.0260 |
| ENV_2025_04_0151 | SAMEA | 0.9967 | 0.0000 | 0.0000 | 0.0032 |
| ENV_2025_04_0088 | SAMEA | 0.9999 | 0.0000 | 0.0000 | 0.0000 |
| ENV_2025_04_0366 | SAMEA | 0.0052 | 0.0000 | 0.0001 | 0.9947 |
| ENV_2025_04_0129 | SAMEA | 0.0054 | 0.0000 | 0.0001 | 0.9945 |
| ENV_2025_04_0466 | SAMEA | 1.0000 | 0.0000 | 0.0000 | 0.0000 |
| ENV_2025_04_0467 | SAMEA | 0.9989 | 0.0000 | 0.0007 | 0.0004 |
| ENV_2025_04_0098 | SAMEA | 0.2751 | 0.0000 | 0.0001 | 0.7248 |
| ENV_2025_04_0859 | SAMEA | 0.9960 | 0.0000 | 0.0038 | 0.0002 |
| ENV_2025_04_0603 | SAMEA | 0.0000 | 0.0000 | 0.0000 | 1.0000 |
| ENV_2025_04_0717 | SAMEA | 0.0000 | 0.0000 | 0.0000 | 1.0000 |
| ENV_2025_04_0802 | SAMEA | 0.0000 | 0.0000 | 0.0000 | 1.0000 |
| ENV_2025_04_0556 | SAMEA | 0.8475 | 0.0000 | 0.0001 | 0.1524 |
| ENV_2025_04_0570 | SAMEA | 0.9945 | 0.0000 | 0.0001 | 0.0054 |
| EUC_MS_1017 | SAMEA | 0.4178 | 0.0000 | 0.0000 | 0.5822 |
| EUC_MS_1030 | SAMEA | 0.5874 | 0.0000 | 0.0001 | 0.4125 |
| EUC_MS_1031 | SAMEA | 0.9970 | 0.0000 | 0.0000 | 0.0030 |
| EUC_MS_1032 | SAMEA | 1.0000 | 0.0000 | 0.0000 | 0.0000 |
| EUC_MS_1035 | SAMEA | 0.9999 | 0.0000 | 0.0000 | 0.0001 |
| EUC_MS_1036 | SAMEA | 0.2131 | 0.0000 | 0.0002 | 0.7867 |
| EUC_MS_135 | SAMEA | 0.9987 | 0.0000 | 0.0000 | 0.0013 |
| EUC_MS_160 | SAMEA | 0.8927 | 0.0000 | 0.0000 | 0.1073 |
| EUC_MS_204 | SAMEA | 0.9999 | 0.0000 | 0.0000 | 0.0001 |
| EUC_MS_2195 | SAMEA | 0.0604 | 0.0000 | 0.0000 | 0.9396 |
| EUC_MS_2198 | SAMEA | 0.0064 | 0.0000 | 0.0000 | 0.9936 |
| EUC_MS_2199 | SAMEA | 0.1348 | 0.0000 | 0.0000 | 0.8652 |
| EUC_MS_2203 | SAMEA | 0.0001 | 0.0000 | 0.0000 | 0.9998 |
| EUC_MS_2204 | SAMEA | 0.0044 | 0.0000 | 0.0000 | 0.9956 |
| EUC_MS_2208 | SAMEA | 0.0810 | 0.0000 | 0.0000 | 0.9190 |
| EUC_MS_2209 | SAMEA | 0.8846 | 0.0000 | 0.0000 | 0.1154 |
| EUC_MS_2214 | SAMEA | 0.8210 | 0.0000 | 0.0000 | 0.1790 |
| EUC_MS_2219 | SAMEA | 0.7311 | 0.0000 | 0.0000 | 0.2689 |
| EUC_MS_2220 | SAMEA | 0.2784 | 0.0000 | 0.0001 | 0.7215 |
| EUC_MS_2230 | SAMEA | 0.0357 | 0.0000 | 0.0000 | 0.9643 |
| EUC_MS_2231 | SAMEA | 0.0064 | 0.0000 | 0.0000 | 0.9936 |
| EUC_MS_241 | SAMEA | 0.9873 | 0.0000 | 0.0000 | 0.0127 |
| EUC_MS_2584 | SAMEA | 0.0000 | 0.0000 | 0.0000 | 1.0000 |
| EUC_MS_268 | SAMEA | 0.9532 | 0.0000 | 0.0005 | 0.0463 |
| EUC_MS_273 | SAMEA | 0.9241 | 0.0000 | 0.0000 | 0.0759 |
| EUC_MS_274 | SAMEA | 0.9735 | 0.0000 | 0.0000 | 0.0265 |
| EUC_MS_277 | SAMEA | 0.9022 | 0.0000 | 0.0000 | 0.0978 |
| EUC_MS_294 | SAMEA | 0.9992 | 0.0000 | 0.0007 | 0.0001 |
| EUC_MS_311 | SAMEA | 0.9957 | 0.0000 | 0.0000 | 0.0043 |
| EUC_MS_326 | SAMEA | 1.0000 | 0.0000 | 0.0000 | 0.0000 |

| code | cultivated_cluster_short | membership_probabilities_wild_cluster_short | | | |
|---|---|---|---|---|---|
| | | **CAUME** | **SPAIN** | **IRTUR** | **SAARA** |
| EUC_MS_339 | SAMEA | 0.9861 | 0.0000 | 0.0000 | 0.0139 |
| EUC_MS_355 | SAMEA | 0.9749 | 0.0000 | 0.0000 | 0.0251 |
| EUC_MS_384 | SAMEA | 0.0000 | 0.0000 | 0.0000 | 1.0000 |
| EUC_MS_400 | SAMEA | 0.2834 | 0.0000 | 0.0028 | 0.7138 |
| P04_EUC_MS_1017 | SAMEA | 0.4178 | 0.0000 | 0.0000 | 0.5822 |
| P04_EUC_MS_1018 | SAMEA | 0.9999 | 0.0000 | 0.0000 | 0.0001 |
| P04_EUC_MS_1019 | SAMEA | 0.3527 | 0.0000 | 0.0000 | 0.6473 |
| P04_EUC_MS_1023 | SAMEA | 0.9894 | 0.0000 | 0.0000 | 0.0106 |
| P08_EUC_MS_1026 | SAMEA | 0.5455 | 0.0000 | 0.0000 | 0.4545 |
| P08_EUC_MS_1027 | SAMEA | 0.9989 | 0.0000 | 0.0000 | 0.0011 |
| P08_EUC_MS_1030 | SAMEA | 0.5874 | 0.0000 | 0.0001 | 0.4125 |
| P08_EUC_MS_1031 | SAMEA | 0.9970 | 0.0000 | 0.0000 | 0.0030 |
| P08_EUC_MS_1032 | SAMEA | 1.0000 | 0.0000 | 0.0000 | 0.0000 |
| P04_EUC_MS_1033 | SAMEA | 0.0006 | 0.0000 | 0.0000 | 0.9994 |
| P04_EUC_MS_1035 | SAMEA | 0.9999 | 0.0000 | 0.0000 | 0.0001 |
| P04_EUC_MS_1036 | SAMEA | 0.2131 | 0.0000 | 0.0002 | 0.7867 |
| P04_EUC_MS_1038 | SAMEA | 0.9705 | 0.0000 | 0.0000 | 0.0295 |
| P04_EUC_MS_1039 | SAMEA | 0.0196 | 0.0000 | 0.0000 | 0.9804 |
| P04_EUC_MS_1040 | SAMEA | 0.9945 | 0.0000 | 0.0000 | 0.0055 |
| P08_EUC_MS_1041 | SAMEA | 0.6035 | 0.0000 | 0.0000 | 0.3965 |
| P08_EUC_MS_1042 | SAMEA | 0.9983 | 0.0000 | 0.0000 | 0.0017 |
| P08_EUC_MS_1043 | SAMEA | 0.2063 | 0.0000 | 0.0000 | 0.7937 |
| P08_EUC_MS_1044 | SAMEA | 0.0068 | 0.0000 | 0.0000 | 0.9932 |
| P08_EUC_MS_1045 | SAMEA | 0.8854 | 0.0000 | 0.0001 | 0.1145 |
| P08_EUC_MS_1047 | SAMEA | 0.9976 | 0.0000 | 0.0000 | 0.0024 |
| P08_EUC_MS_1048 | SAMEA | 0.8565 | 0.0000 | 0.0000 | 0.1435 |
| P04_EUC_MS_1057 | SAMEA | 0.3978 | 0.0000 | 0.0001 | 0.6021 |
| P04_EUC_MS_1058 | SAMEA | 0.0600 | 0.0000 | 0.0001 | 0.9399 |
| P04_EUC_MS_1059 | SAMEA | 0.0469 | 0.0000 | 0.0000 | 0.9531 |
| P04_EUC_MS_1060 | SAMEA | 0.9785 | 0.0000 | 0.0000 | 0.0214 |
| P04_EUC_MS_1061 | SAMEA | 0.3670 | 0.0000 | 0.0000 | 0.6329 |
| P04_EUC_MS_1062 | SAMEA | 0.0097 | 0.0000 | 0.0000 | 0.9902 |
| P04_EUC_MS_1063 | SAMEA | 0.9121 | 0.0000 | 0.0000 | 0.0879 |
| P04_EUC_MS_1064 | SAMEA | 0.9992 | 0.0000 | 0.0000 | 0.0008 |
| P10_EUC_MS_1049 | SAMEA | 0.3150 | 0.0000 | 0.0000 | 0.6850 |
| P10_EUC_MS_1050 | SAMEA | 0.9999 | 0.0000 | 0.0000 | 0.0001 |
| P10_EUC_MS_1051 | SAMEA | 0.9985 | 0.0000 | 0.0000 | 0.0015 |
| P10_EUC_MS_1052 | SAMEA | 0.9984 | 0.0000 | 0.0000 | 0.0016 |
| P10_EUC_MS_1053 | SAMEA | 0.9998 | 0.0000 | 0.0000 | 0.0002 |
| P10_EUC_MS_1054 | SAMEA | 0.7957 | 0.0000 | 0.2017 | 0.0026 |
| P10_EUC_MS_1055 | SAMEA | 0.4673 | 0.0000 | 0.0000 | 0.5327 |
| P10_EUC_MS_1056 | SAMEA | 0.8159 | 0.0000 | 0.0000 | 0.1841 |
| P01_EUC_MS_1034 | SAMEA | 0.0897 | 0.0000 | 0.0000 | 0.9103 |
| P03_EUC_MS_1055 | SAMEA | 0.5124 | 0.0000 | 0.0000 | 0.4876 |
| P06_EUC_MS_1029 | SAMEA | 0.0000 | 0.0000 | 0.0000 | 1.0000 |
| P06_EUC_MS_1031 | SAMEA | 0.0780 | 0.0000 | 0.0001 | 0.9219 |
| P06_EUC_MS_1032 | SAMEA | 0.6052 | 0.0000 | 0.0000 | 0.3948 |
| ENV_2025_03_0471 | SAMEA | 0.0024 | 0.0000 | 0.0000 | 0.9976 |
| ENV_2025_03_0089 | SAMEA | 0.0002 | 0.0000 | 0.0000 | 0.9998 |
| ENV_2025_03_0090 | SAMEA | 0.0000 | 0.0000 | 0.0000 | 1.0000 |
| ENV_2025_03_0336 | SAMEA | 0.0000 | 0.0000 | 0.0000 | 1.0000 |
| ENV_2025_03_0137 | SAMEA | 0.0000 | 0.0000 | 0.0000 | 1.0000 |
| ENV_2025_03_0521 | SAMEA | 0.0005 | 0.0000 | 0.0001 | 0.9995 |
| ENV_2025_03_0522 | SAMEA | 0.0000 | 0.0000 | 0.0000 | 1.0000 |

| code | cultivated_cluster_short | membership_probabilities_wild_cluster_short | | | |
|---|---|---|---|---|---|
| | | **CAUME** | **SPAIN** | **IRTUR** | **SAARA** |
| ENV_2025_03_0523 | SAMEA | 0.0000 | 0.0000 | 0.0000 | 1.0000 |
| ENV_2025_03_0524 | SAMEA | 0.0000 | 0.0000 | 0.0000 | 1.0000 |
| ENV_2025_03_0526 | SAMEA | 0.0000 | 0.0000 | 0.0000 | 1.0000 |
| ENV_2025_03_0514 | SAMEA | 0.0000 | 0.0000 | 0.0000 | 1.0000 |
| ENV_2025_03_0129 | SAMEA | 0.0000 | 0.0000 | 0.0000 | 1.0000 |
| ENV_2025_03_0043 | SAMEA | 0.0007 | 0.0000 | 0.0000 | 0.9993 |
| ENV_2025_03_0420 | SAMEA | 0.0005 | 0.0000 | 0.0000 | 0.9995 |
| ENV_2025_03_0423 | SAMEA | 0.0003 | 0.0000 | 0.0021 | 0.9976 |
| ENV_2025_03_0352 | SAMEA | 0.0000 | 0.0000 | 0.0000 | 1.0000 |
| ENV_2025_03_0158 | SAMEA | 0.0021 | 0.0000 | 0.0000 | 0.9979 |
| ENV_2025_03_0151 | SAMEA | 0.0003 | 0.0000 | 0.0021 | 0.9976 |
| ENV_2025_03_0337 | SAMEA | 0.0000 | 0.0000 | 0.0000 | 1.0000 |
| ENV_2025_03_0338 | SAMEA | 0.0000 | 0.0000 | 0.0000 | 1.0000 |
| ENV_2025_03_0340 | SAMEA | 0.3459 | 0.0000 | 0.5987 | 0.0554 |
| ENV_2025_03_0341 | SAMEA | 0.4537 | 0.0000 | 0.4979 | 0.0484 |
| ENV_2025_03_0320 | NAMER | 1.0000 | 0.0000 | 0.0000 | 0.0000 |
| ENV_2025_03_0065 | NAMER | 1.0000 | 0.0000 | 0.0000 | 0.0000 |
| ENV_2025_03_0166 | NAMER | 1.0000 | 0.0000 | 0.0000 | 0.0000 |
| ENV_2025_06_0071 | NAMER | 1.0000 | 0.0000 | 0.0000 | 0.0000 |
| ENV_2025_03_0388 | NAMER | 1.0000 | 0.0000 | 0.0000 | 0.0000 |
| ENV_2025_03_0396 | NAMER | 1.0000 | 0.0000 | 0.0000 | 0.0000 |
| ENV_2025_03_0102 | NAMER | 1.0000 | 0.0000 | 0.0000 | 0.0000 |
| ENV_2025_04_0154 | NAMER | 1.0000 | 0.0000 | 0.0000 | 0.0000 |
| EUC_MS_0133 | NAMER | 1.0000 | 0.0000 | 0.0000 | 0.0000 |
| EUC_MS_149 | NAMER | 1.0000 | 0.0000 | 0.0000 | 0.0000 |
| EUC_MS_151 | NAMER | 1.0000 | 0.0000 | 0.0000 | 0.0000 |
| EUC_MS_158 | NAMER | 1.0000 | 0.0000 | 0.0000 | 0.0000 |
| EUC_MS_159 | NAMER | 1.0000 | 0.0000 | 0.0000 | 0.0000 |
| EUC_MS_198 | NAMER | 1.0000 | 0.0000 | 0.0000 | 0.0000 |
| EUC_MS_199 | NAMER | 1.0000 | 0.0000 | 0.0000 | 0.0000 |
| EUC_MS_205 | NAMER | 1.0000 | 0.0000 | 0.0000 | 0.0000 |
| EUC_MS_2192 | NAMER | 1.0000 | 0.0000 | 0.0000 | 0.0000 |
| EUC_MS_2193 | NAMER | 0.9996 | 0.0000 | 0.0000 | 0.0004 |
| EUC_MS_2194 | NAMER | 1.0000 | 0.0000 | 0.0000 | 0.0000 |
| EUC_MS_2196 | NAMER | 1.0000 | 0.0000 | 0.0000 | 0.0000 |
| EUC_MS_2197 | NAMER | 1.0000 | 0.0000 | 0.0000 | 0.0000 |
| EUC_MS_2200 | NAMER | 1.0000 | 0.0000 | 0.0000 | 0.0000 |
| EUC_MS_2201 | NAMER | 1.0000 | 0.0000 | 0.0000 | 0.0000 |
| EUC_MS_2202 | NAMER | 1.0000 | 0.0000 | 0.0000 | 0.0000 |
| EUC_MS_2206 | NAMER | 1.0000 | 0.0000 | 0.0000 | 0.0000 |
| EUC_MS_2207 | NAMER | 1.0000 | 0.0000 | 0.0000 | 0.0000 |
| EUC_MS_2210 | NAMER | 1.0000 | 0.0000 | 0.0000 | 0.0000 |
| EUC_MS_2211 | NAMER | 1.0000 | 0.0000 | 0.0000 | 0.0000 |
| EUC_MS_2212 | NAMER | 1.0000 | 0.0000 | 0.0000 | 0.0000 |
| EUC_MS_2216 | NAMER | 1.0000 | 0.0000 | 0.0000 | 0.0000 |
| EUC_MS_2221 | NAMER | 1.0000 | 0.0000 | 0.0000 | 0.0000 |
| EUC_MS_2222 | NAMER | 1.0000 | 0.0000 | 0.0000 | 0.0000 |
| EUC_MS_2232 | NAMER | 1.0000 | 0.0000 | 0.0000 | 0.0000 |
| EUC_MS_2233 | NAMER | 1.0000 | 0.0000 | 0.0000 | 0.0000 |
| EUC_MS_2234 | NAMER | 1.0000 | 0.0000 | 0.0000 | 0.0000 |
| EUC_MS_247 | NAMER | 1.0000 | 0.0000 | 0.0000 | 0.0000 |
| EUC_MS_248 | NAMER | 1.0000 | 0.0000 | 0.0000 | 0.0000 |
| EUC_MS_249 | NAMER | 1.0000 | 0.0000 | 0.0000 | 0.0000 |
| EUC_MS_250 | NAMER | 1.0000 | 0.0000 | 0.0000 | 0.0000 |

| code | cultivated_cluster_short | membership_probabilities_wild_cluster_short | | | |
|---|---|---|---|---|---|
| | | **CAUME** | **SPAIN** | **IRTUR** | **SAARA** |
| EUC_MS_251 | NAMER | 1.0000 | 0.0000 | 0.0000 | 0.0000 |
| EUC_MS_0252 | NAMER | 1.0000 | 0.0000 | 0.0000 | 0.0000 |
| EUC_MS_253 | NAMER | 1.0000 | 0.0000 | 0.0000 | 0.0000 |
| EUC_MS_254 | NAMER | 1.0000 | 0.0000 | 0.0000 | 0.0000 |
| EUC_MS_255 | NAMER | 1.0000 | 0.0000 | 0.0000 | 0.0000 |
| EUC_MS_256 | NAMER | 1.0000 | 0.0000 | 0.0000 | 0.0000 |
| EUC_MS_0257 | NAMER | 1.0000 | 0.0000 | 0.0000 | 0.0000 |
| EUC_MS_258 | NAMER | 1.0000 | 0.0000 | 0.0000 | 0.0000 |
| EUC_MS_259 | NAMER | 1.0000 | 0.0000 | 0.0000 | 0.0000 |
| EUC_MS_260 | NAMER | 1.0000 | 0.0000 | 0.0000 | 0.0000 |
| EUC_MS_261 | NAMER | 1.0000 | 0.0000 | 0.0000 | 0.0000 |
| EUC_MS_262 | NAMER | 1.0000 | 0.0000 | 0.0000 | 0.0000 |
| EUC_MS_263 | NAMER | 1.0000 | 0.0000 | 0.0000 | 0.0000 |
| EUC_MS_264 | NAMER | 1.0000 | 0.0000 | 0.0000 | 0.0000 |
| EUC_MS_265 | NAMER | 1.0000 | 0.0000 | 0.0000 | 0.0000 |
| EUC_MS_266 | NAMER | 1.0000 | 0.0000 | 0.0000 | 0.0000 |
| EUC_MS_267 | NAMER | 1.0000 | 0.0000 | 0.0000 | 0.0000 |
| EUC_MS_269 | NAMER | 1.0000 | 0.0000 | 0.0000 | 0.0000 |
| EUC_MS_270 | NAMER | 1.0000 | 0.0000 | 0.0000 | 0.0000 |
| EUC_MS_0271 | NAMER | 1.0000 | 0.0000 | 0.0000 | 0.0000 |
| EUC_MS_272 | NAMER | 1.0000 | 0.0000 | 0.0000 | 0.0000 |
| EUC_MS_275 | NAMER | 1.0000 | 0.0000 | 0.0000 | 0.0000 |
| EUC_MS_276 | NAMER | 1.0000 | 0.0000 | 0.0000 | 0.0000 |
| EUC_MS_278 | NAMER | 1.0000 | 0.0000 | 0.0000 | 0.0000 |
| EUC_MS_293 | NAMER | 1.0000 | 0.0000 | 0.0000 | 0.0000 |
| EUC_MS_0312 | NAMER | 1.0000 | 0.0000 | 0.0000 | 0.0000 |
| EUC_MS_313 | NAMER | 1.0000 | 0.0000 | 0.0000 | 0.0000 |
| EUC_MS_314 | NAMER | 1.0000 | 0.0000 | 0.0000 | 0.0000 |
| EUC_MS_324 | NAMER | 1.0000 | 0.0000 | 0.0000 | 0.0000 |
| EUC_MS_341 | NAMER | 1.0000 | 0.0000 | 0.0000 | 0.0000 |
| EUC_MS_342 | NAMER | 1.0000 | 0.0000 | 0.0000 | 0.0000 |
| EUC_MS_368 | NAMER | 1.0000 | 0.0000 | 0.0000 | 0.0000 |
| EUC_MS_369 | NAMER | 1.0000 | 0.0000 | 0.0000 | 0.0000 |
| EUC_MS_373 | NAMER | 1.0000 | 0.0000 | 0.0000 | 0.0000 |
| EUC_MS_399 | NAMER | 1.0000 | 0.0000 | 0.0000 | 0.0000 |
| ENV_2025_03_0319 | WCEUR | 1.0000 | 0.0000 | 0.0000 | 0.0000 |
| ENV_2025_03_0409 | WCEUR | 1.0000 | 0.0000 | 0.0000 | 0.0000 |
| ENV_2025_03_0410 | WCEUR | 1.0000 | 0.0000 | 0.0000 | 0.0000 |
| ENV_2025_03_0411 | WCEUR | 1.0000 | 0.0000 | 0.0000 | 0.0000 |
| ENV_2025_03_0413 | WCEUR | 1.0000 | 0.0000 | 0.0000 | 0.0000 |
| ENV_2025_03_0414 | WCEUR | 1.0000 | 0.0000 | 0.0000 | 0.0000 |
| ENV_2025_03_0416 | WCEUR | 1.0000 | 0.0000 | 0.0000 | 0.0000 |
| ENV_2025_03_0066 | WCEUR | 1.0000 | 0.0000 | 0.0000 | 0.0000 |
| ENV_2025_03_0067 | WCEUR | 1.0000 | 0.0000 | 0.0000 | 0.0000 |
| ENV_2025_03_0068 | WCEUR | 1.0000 | 0.0000 | 0.0000 | 0.0000 |
| ENV_2025_03_0069 | WCEUR | 1.0000 | 0.0000 | 0.0000 | 0.0000 |
| ENV_2025_03_0070 | WCEUR | 1.0000 | 0.0000 | 0.0000 | 0.0000 |
| ENV_2025_03_0163 | WCEUR | 1.0000 | 0.0000 | 0.0000 | 0.0000 |
| ENV_2025_03_0167 | WCEUR | 1.0000 | 0.0000 | 0.0000 | 0.0000 |
| ENV_2025_03_0259 | WCEUR | 1.0000 | 0.0000 | 0.0000 | 0.0000 |
| ENV_2025_03_0260 | WCEUR | 1.0000 | 0.0000 | 0.0000 | 0.0000 |
| ENV_2025_03_0261 | WCEUR | 1.0000 | 0.0000 | 0.0000 | 0.0000 |
| ENV_2025_03_0262 | WCEUR | 1.0000 | 0.0000 | 0.0000 | 0.0000 |
| ENV_2025_03_0264 | WCEUR | 1.0000 | 0.0000 | 0.0000 | 0.0000 |

| code | cultivated_cluster_short | membership_probabilities_wild_cluster_short | | | |
|---|---|---|---|---|---|
| | | **CAUME** | **SPAIN** | **IRTUR** | **SAARA** |
| ENV_2025_06_0065 | WCEUR | 1.0000 | 0.0000 | 0.0000 | 0.0000 |
| ENV_2025_06_0066 | WCEUR | 1.0000 | 0.0000 | 0.0000 | 0.0000 |
| ENV_2025_06_0067 | WCEUR | 1.0000 | 0.0000 | 0.0000 | 0.0000 |
| ENV_2025_06_0068 | WCEUR | 1.0000 | 0.0000 | 0.0000 | 0.0000 |
| ENV_2025_06_0070 | WCEUR | 1.0000 | 0.0000 | 0.0000 | 0.0000 |
| ENV_2025_03_0555 | WCEUR | 1.0000 | 0.0000 | 0.0000 | 0.0000 |
| ENV_2025_03_0556 | WCEUR | 1.0000 | 0.0000 | 0.0000 | 0.0000 |
| ENV_2025_03_0558 | WCEUR | 1.0000 | 0.0000 | 0.0000 | 0.0000 |
| ENV_2025_03_0276 | WCEUR | 1.0000 | 0.0000 | 0.0000 | 0.0000 |
| ENV_2025_03_0178 | WCEUR | 1.0000 | 0.0000 | 0.0000 | 0.0000 |
| ENV_2025_03_0179 | WCEUR | 1.0000 | 0.0000 | 0.0000 | 0.0000 |
| ENV_2025_03_0010 | WCEUR | 1.0000 | 0.0000 | 0.0000 | 0.0000 |
| ENV_2025_03_0016 | WCEUR | 1.0000 | 0.0000 | 0.0000 | 0.0000 |
| ENV_2025_03_0110 | WCEUR | 1.0000 | 0.0000 | 0.0000 | 0.0000 |
| ENV_2025_03_0111 | WCEUR | 1.0000 | 0.0000 | 0.0000 | 0.0000 |
| ENV_2025_03_0112 | WCEUR | 1.0000 | 0.0000 | 0.0000 | 0.0000 |
| ENV_2025_06_0011 | WCEUR | 1.0000 | 0.0000 | 0.0000 | 0.0000 |
| ENV_2025_06_0013 | WCEUR | 1.0000 | 0.0000 | 0.0000 | 0.0000 |
| ENV_2025_03_0485 | WCEUR | 1.0000 | 0.0000 | 0.0000 | 0.0000 |
| ENV_2025_03_0487 | WCEUR | 1.0000 | 0.0000 | 0.0000 | 0.0000 |
| ENV_2025_03_0002 | WCEUR | 1.0000 | 0.0000 | 0.0000 | 0.0000 |
| ENV_2025_03_0006 | WCEUR | 1.0000 | 0.0000 | 0.0000 | 0.0000 |
| ENV_2025_03_0008 | WCEUR | 1.0000 | 0.0000 | 0.0000 | 0.0000 |
| ENV_2025_03_0397 | WCEUR | 1.0000 | 0.0000 | 0.0000 | 0.0000 |
| ENV_2025_03_0399 | WCEUR | 1.0000 | 0.0000 | 0.0000 | 0.0000 |
| ENV_2025_03_0303 | WCEUR | 1.0000 | 0.0000 | 0.0000 | 0.0000 |
| ENV_2025_03_0304 | WCEUR | 1.0000 | 0.0000 | 0.0000 | 0.0000 |
| ENV_2025_03_0097 | WCEUR | 1.0000 | 0.0000 | 0.0000 | 0.0000 |
| ENV_2025_03_0511 | WCEUR | 1.0000 | 0.0000 | 0.0000 | 0.0000 |
| ENV_2025_03_0512 | WCEUR | 1.0000 | 0.0000 | 0.0000 | 0.0000 |
| ENV_2025_03_0113 | WCEUR | 1.0000 | 0.0000 | 0.0000 | 0.0000 |
| ENV_2025_03_0114 | WCEUR | 1.0000 | 0.0000 | 0.0000 | 0.0000 |
| ENV_2025_03_0115 | WCEUR | 1.0000 | 0.0000 | 0.0000 | 0.0000 |
| ENV_2025_03_0116 | WCEUR | 1.0000 | 0.0000 | 0.0000 | 0.0000 |
| ENV_2025_03_0117 | WCEUR | 1.0000 | 0.0000 | 0.0000 | 0.0000 |
| ENV_2025_03_0118 | WCEUR | 1.0000 | 0.0000 | 0.0000 | 0.0000 |
| ENV_2025_03_0119 | WCEUR | 1.0000 | 0.0000 | 0.0000 | 0.0000 |
| ENV_2025_03_0120 | WCEUR | 1.0000 | 0.0000 | 0.0000 | 0.0000 |
| ENV_2025_06_0017 | WCEUR | 1.0000 | 0.0000 | 0.0000 | 0.0000 |
| ENV_2025_06_0018 | WCEUR | 1.0000 | 0.0000 | 0.0000 | 0.0000 |
| ENV_2025_06_0020 | WCEUR | 1.0000 | 0.0000 | 0.0000 | 0.0000 |
| ENV_2025_06_0021 | WCEUR | 1.0000 | 0.0000 | 0.0000 | 0.0000 |
| ENV_2025_03_0019 | WCEUR | 1.0000 | 0.0000 | 0.0000 | 0.0000 |
| ENV_2025_03_0287 | WCEUR | 1.0000 | 0.0000 | 0.0000 | 0.0000 |
| ENV_2025_03_0332 | WCEUR | 1.0000 | 0.0000 | 0.0000 | 0.0000 |
| ENV_2025_03_0020 | WCEUR | 1.0000 | 0.0000 | 0.0000 | 0.0000 |
| ENV_2025_04_0093 | WCEUR | 1.0000 | 0.0000 | 0.0000 | 0.0000 |
| ENV_2025_04_0214 | WCEUR | 1.0000 | 0.0000 | 0.0000 | 0.0000 |
| ENV_2025_04_0340 | WCEUR | 1.0000 | 0.0000 | 0.0000 | 0.0000 |
| ENV_2025_04_0756 | WCEUR | 1.0000 | 0.0000 | 0.0000 | 0.0000 |
| EUC_MS_001 | WCEUR | 1.0000 | 0.0000 | 0.0000 | 0.0000 |
| EUC_MS_002 | WCEUR | 1.0000 | 0.0000 | 0.0000 | 0.0000 |
| EUC_MS_003 | WCEUR | 1.0000 | 0.0000 | 0.0000 | 0.0000 |
| EUC_MS_006 | WCEUR | 1.0000 | 0.0000 | 0.0000 | 0.0000 |

| code | cultivated_cluster_short | membership_probabilities_wild_cluster_short | | | |
| --- | --- | --- | --- | --- | --- |
| | | CAUME | SPAIN | IRTUR | SAARA |
| EUC_MS_007 | WCEUR | 1.0000 | 0.0000 | 0.0000 | 0.0000 |
| EUC_MS_0008 | WCEUR | 1.0000 | 0.0000 | 0.0000 | 0.0000 |
| EUC_MS_009 | WCEUR | 1.0000 | 0.0000 | 0.0000 | 0.0000 |
| EUC_MS_010 | WCEUR | 1.0000 | 0.0000 | 0.0000 | 0.0000 |
| EUC_MS_011 | WCEUR | 1.0000 | 0.0000 | 0.0000 | 0.0000 |
| EUC_MS_016 | WCEUR | 1.0000 | 0.0000 | 0.0000 | 0.0000 |
| EUC_MS_019 | WCEUR | 1.0000 | 0.0000 | 0.0000 | 0.0000 |
| EUC_MS_020 | WCEUR | 1.0000 | 0.0000 | 0.0000 | 0.0000 |
| EUC_MS_021 | WCEUR | 1.0000 | 0.0000 | 0.0000 | 0.0000 |
| EUC_MS_022 | WCEUR | 1.0000 | 0.0000 | 0.0000 | 0.0000 |
| EUC_MS_023 | WCEUR | 1.0000 | 0.0000 | 0.0000 | 0.0000 |
| EUC_MS_025 | WCEUR | 1.0000 | 0.0000 | 0.0000 | 0.0000 |
| EUC_MS_027 | WCEUR | 1.0000 | 0.0000 | 0.0000 | 0.0000 |
| EUC_MS_031 | WCEUR | 1.0000 | 0.0000 | 0.0000 | 0.0000 |
| EUC_MS_032 | WCEUR | 1.0000 | 0.0000 | 0.0000 | 0.0000 |
| EUC_MS_033 | WCEUR | 1.0000 | 0.0000 | 0.0000 | 0.0000 |
| EUC_MS_036 | WCEUR | 1.0000 | 0.0000 | 0.0000 | 0.0000 |
| EUC_MS_037 | WCEUR | 1.0000 | 0.0000 | 0.0000 | 0.0000 |
| EUC_MS_038 | WCEUR | 1.0000 | 0.0000 | 0.0000 | 0.0000 |
| EUC_MS_039 | WCEUR | 1.0000 | 0.0000 | 0.0000 | 0.0000 |
| EUC_MS_043 | WCEUR | 1.0000 | 0.0000 | 0.0000 | 0.0000 |
| EUC_MS_044 | WCEUR | 1.0000 | 0.0000 | 0.0000 | 0.0000 |
| EUC_MS_045 | WCEUR | 1.0000 | 0.0000 | 0.0000 | 0.0000 |
| EUC_MS_047 | WCEUR | 1.0000 | 0.0000 | 0.0000 | 0.0000 |
| EUC_MS_048 | WCEUR | 1.0000 | 0.0000 | 0.0000 | 0.0000 |
| EUC_MS_049 | WCEUR | 1.0000 | 0.0000 | 0.0000 | 0.0000 |
| EUC_MS_051 | WCEUR | 1.0000 | 0.0000 | 0.0000 | 0.0000 |
| EUC_MS_052 | WCEUR | 1.0000 | 0.0000 | 0.0000 | 0.0000 |
| EUC_MS_055 | WCEUR | 1.0000 | 0.0000 | 0.0000 | 0.0000 |
| EUC_MS_057 | WCEUR | 1.0000 | 0.0000 | 0.0000 | 0.0000 |
| EUC_MS_058 | WCEUR | 1.0000 | 0.0000 | 0.0000 | 0.0000 |
| EUC_MS_059 | WCEUR | 1.0000 | 0.0000 | 0.0000 | 0.0000 |
| EUC_MS_060 | WCEUR | 1.0000 | 0.0000 | 0.0000 | 0.0000 |
| EUC_MS_061 | WCEUR | 1.0000 | 0.0000 | 0.0000 | 0.0000 |
| EUC_MS_062 | WCEUR | 1.0000 | 0.0000 | 0.0000 | 0.0000 |
| EUC_MS_063 | WCEUR | 1.0000 | 0.0000 | 0.0000 | 0.0000 |
| EUC_MS_0064 | WCEUR | 1.0000 | 0.0000 | 0.0000 | 0.0000 |
| EUC_MS_065 | WCEUR | 1.0000 | 0.0000 | 0.0000 | 0.0000 |
| EUC_MS_066 | WCEUR | 1.0000 | 0.0000 | 0.0000 | 0.0000 |
| EUC_MS_067 | WCEUR | 1.0000 | 0.0000 | 0.0000 | 0.0000 |
| EUC_MS_068 | WCEUR | 1.0000 | 0.0000 | 0.0000 | 0.0000 |
| EUC_MS_070 | WCEUR | 1.0000 | 0.0000 | 0.0000 | 0.0000 |
| EUC_MS_071 | WCEUR | 1.0000 | 0.0000 | 0.0000 | 0.0000 |
| EUC_MS_072 | WCEUR | 1.0000 | 0.0000 | 0.0000 | 0.0000 |
| EUC_MS_073 | WCEUR | 1.0000 | 0.0000 | 0.0000 | 0.0000 |
| EUC_MS_074 | WCEUR | 1.0000 | 0.0000 | 0.0000 | 0.0000 |
| EUC_MS_075 | WCEUR | 1.0000 | 0.0000 | 0.0000 | 0.0000 |
| EUC_MS_076 | WCEUR | 1.0000 | 0.0000 | 0.0000 | 0.0000 |
| EUC_MS_077 | WCEUR | 1.0000 | 0.0000 | 0.0000 | 0.0000 |
| EUC_MS_078 | WCEUR | 1.0000 | 0.0000 | 0.0000 | 0.0000 |
| EUC_MS_079 | WCEUR | 1.0000 | 0.0000 | 0.0000 | 0.0000 |
| EUC_MS_080 | WCEUR | 1.0000 | 0.0000 | 0.0000 | 0.0000 |
| EUC_MS_081 | WCEUR | 1.0000 | 0.0000 | 0.0000 | 0.0000 |
| EUC_MS_082 | WCEUR | 1.0000 | 0.0000 | 0.0000 | 0.0000 |

| code | cultivated_cluster_short | membership_probabilities_wild_cluster_short | | | |
|---|---|---|---|---|---|
| | | CAUME | SPAIN | IRTUR | SAARA |
| EUC_MS_085 | WCEUR | 1.0000 | 0.0000 | 0.0000 | 0.0000 |
| EUC_MS_087 | WCEUR | 1.0000 | 0.0000 | 0.0000 | 0.0000 |
| EUC_MS_088 | WCEUR | 1.0000 | 0.0000 | 0.0000 | 0.0000 |
| EUC_MS_089 | WCEUR | 1.0000 | 0.0000 | 0.0000 | 0.0000 |
| EUC_MS_090 | WCEUR | 1.0000 | 0.0000 | 0.0000 | 0.0000 |
| EUC_MS_091 | WCEUR | 1.0000 | 0.0000 | 0.0000 | 0.0000 |
| EUC_MS_092 | WCEUR | 1.0000 | 0.0000 | 0.0000 | 0.0000 |
| EUC_MS_093 | WCEUR | 1.0000 | 0.0000 | 0.0000 | 0.0000 |
| EUC_MS_094 | WCEUR | 1.0000 | 0.0000 | 0.0000 | 0.0000 |
| EUC_MS_095 | WCEUR | 1.0000 | 0.0000 | 0.0000 | 0.0000 |
| EUC_MS_096 | WCEUR | 1.0000 | 0.0000 | 0.0000 | 0.0000 |
| EUC_MS_097 | WCEUR | 1.0000 | 0.0000 | 0.0000 | 0.0000 |
| EUC_MS_099 | WCEUR | 1.0000 | 0.0000 | 0.0000 | 0.0000 |
| EUC_MS_100 | WCEUR | 1.0000 | 0.0000 | 0.0000 | 0.0000 |
| EUC_MS_1009 | WCEUR | 1.0000 | 0.0000 | 0.0000 | 0.0000 |
| EUC_MS_1010 | WCEUR | 1.0000 | 0.0000 | 0.0000 | 0.0000 |
| EUC_MS_1011 | WCEUR | 1.0000 | 0.0000 | 0.0000 | 0.0000 |
| EUC_MS_1012 | WCEUR | 1.0000 | 0.0000 | 0.0000 | 0.0000 |
| EUC_MS_1013 | WCEUR | 1.0000 | 0.0000 | 0.0000 | 0.0000 |
| EUC_MS_1014 | WCEUR | 1.0000 | 0.0000 | 0.0000 | 0.0000 |
| EUC_MS_1015 | WCEUR | 1.0000 | 0.0000 | 0.0000 | 0.0000 |
| EUC_MS_1016 | WCEUR | 1.0000 | 0.0000 | 0.0000 | 0.0000 |
| EUC_MS_103 | WCEUR | 1.0000 | 0.0000 | 0.0000 | 0.0000 |
| P09_EUC_MS_1067 | WCEUR | 1.0000 | 0.0000 | 0.0000 | 0.0000 |
| EUC_MS_105 | WCEUR | 1.0000 | 0.0000 | 0.0000 | 0.0000 |
| EUC_MS_106 | WCEUR | 1.0000 | 0.0000 | 0.0000 | 0.0000 |
| EUC_MS_113 | WCEUR | 1.0000 | 0.0000 | 0.0000 | 0.0000 |
| EUC_MS_115 | WCEUR | 1.0000 | 0.0000 | 0.0000 | 0.0000 |
| EUC_MS_119 | WCEUR | 1.0000 | 0.0000 | 0.0000 | 0.0000 |
| EUC_MS_120 | WCEUR | 1.0000 | 0.0000 | 0.0000 | 0.0000 |
| EUC_MS_0122 | WCEUR | 1.0000 | 0.0000 | 0.0000 | 0.0000 |
| EUC_MS_123 | WCEUR | 1.0000 | 0.0000 | 0.0000 | 0.0000 |
| EUC_MS_127 | WCEUR | 1.0000 | 0.0000 | 0.0000 | 0.0000 |
| EUC_MS_137 | WCEUR | 1.0000 | 0.0000 | 0.0000 | 0.0000 |
| EUC_MS_138 | WCEUR | 1.0000 | 0.0000 | 0.0000 | 0.0000 |
| EUC_MS_139 | WCEUR | 1.0000 | 0.0000 | 0.0000 | 0.0000 |
| EUC_MS_142 | WCEUR | 1.0000 | 0.0000 | 0.0000 | 0.0000 |
| EUC_MS_148 | WCEUR | 1.0000 | 0.0000 | 0.0000 | 0.0000 |
| EUC_MS_150 | WCEUR | 1.0000 | 0.0000 | 0.0000 | 0.0000 |
| EUC_MS_171 | WCEUR | 1.0000 | 0.0000 | 0.0000 | 0.0000 |
| EUC_MS_173 | WCEUR | 1.0000 | 0.0000 | 0.0000 | 0.0000 |
| EUC_MS_183 | WCEUR | 1.0000 | 0.0000 | 0.0000 | 0.0000 |
| EUC_MS_184 | WCEUR | 1.0000 | 0.0000 | 0.0000 | 0.0000 |
| EUC_MS_185 | WCEUR | 1.0000 | 0.0000 | 0.0000 | 0.0000 |
| EUC_MS_186 | WCEUR | 1.0000 | 0.0000 | 0.0000 | 0.0000 |
| EUC_MS_187 | WCEUR | 1.0000 | 0.0000 | 0.0000 | 0.0000 |
| EUC_MS_188 | WCEUR | 1.0000 | 0.0000 | 0.0000 | 0.0000 |
| EUC_MS_189 | WCEUR | 1.0000 | 0.0000 | 0.0000 | 0.0000 |
| EUC_MS_190 | WCEUR | 1.0000 | 0.0000 | 0.0000 | 0.0000 |
| EUC_MS_191 | WCEUR | 1.0000 | 0.0000 | 0.0000 | 0.0000 |
| EUC_MS_192 | WCEUR | 1.0000 | 0.0000 | 0.0000 | 0.0000 |
| EUC_MS_193 | WCEUR | 1.0000 | 0.0000 | 0.0000 | 0.0000 |
| EUC_MS_194 | WCEUR | 1.0000 | 0.0000 | 0.0000 | 0.0000 |
| EUC_MS_195 | WCEUR | 1.0000 | 0.0000 | 0.0000 | 0.0000 |

| code | cultivated_cluster_short | membership_probabilities_wild_cluster_short | | | |
|---|---|---|---|---|---|
| | | CAUME | SPAIN | IRTUR | SAARA |
| EUC_MS_196 | WCEUR | 1.0000 | 0.0000 | 0.0000 | 0.0000 |
| EUC_MS_197 | WCEUR | 1.0000 | 0.0000 | 0.0000 | 0.0000 |
| EUC_MS_200 | WCEUR | 1.0000 | 0.0000 | 0.0000 | 0.0000 |
| EUC_MS_201 | WCEUR | 1.0000 | 0.0000 | 0.0000 | 0.0000 |
| EUC_MS_202 | WCEUR | 1.0000 | 0.0000 | 0.0000 | 0.0000 |
| EUC_MS_203 | WCEUR | 1.0000 | 0.0000 | 0.0000 | 0.0000 |
| EUC_MS_215 | WCEUR | 1.0000 | 0.0000 | 0.0000 | 0.0000 |
| EUC_MS_2191 | WCEUR | 1.0000 | 0.0000 | 0.0000 | 0.0000 |
| EUC_MS_2236 | WCEUR | 1.0000 | 0.0000 | 0.0000 | 0.0000 |
| EUC_MS_243 | WCEUR | 1.0000 | 0.0000 | 0.0000 | 0.0000 |
| EUC_MS_246 | WCEUR | 1.0000 | 0.0000 | 0.0000 | 0.0000 |
| EUC_MS_2581 | WCEUR | 1.0000 | 0.0000 | 0.0000 | 0.0000 |
| EUC_MS_2596 | WCEUR | 1.0000 | 0.0000 | 0.0000 | 0.0000 |
| EUC_MS_279 | WCEUR | 1.0000 | 0.0000 | 0.0000 | 0.0000 |
| EUC_MS_280 | WCEUR | 1.0000 | 0.0000 | 0.0000 | 0.0000 |
| EUC_MS_281 | WCEUR | 1.0000 | 0.0000 | 0.0000 | 0.0000 |
| EUC_MS_282 | WCEUR | 1.0000 | 0.0000 | 0.0000 | 0.0000 |
| EUC_MS_283 | WCEUR | 1.0000 | 0.0000 | 0.0000 | 0.0000 |
| EUC_MS_317 | WCEUR | 1.0000 | 0.0000 | 0.0000 | 0.0000 |
| EUC_MS_318 | WCEUR | 1.0000 | 0.0000 | 0.0000 | 0.0000 |
| EUC_MS_319 | WCEUR | 1.0000 | 0.0000 | 0.0000 | 0.0000 |
| EUC_MS_320 | WCEUR | 1.0000 | 0.0000 | 0.0000 | 0.0000 |
| EUC_MS_321 | WCEUR | 1.0000 | 0.0000 | 0.0000 | 0.0000 |
| EUC_MS_322 | WCEUR | 1.0000 | 0.0000 | 0.0000 | 0.0000 |
| EUC_MS_331 | WCEUR | 1.0000 | 0.0000 | 0.0000 | 0.0000 |
| EUC_MS_332 | WCEUR | 1.0000 | 0.0000 | 0.0000 | 0.0000 |
| EUC_MS_333 | WCEUR | 1.0000 | 0.0000 | 0.0000 | 0.0000 |
| EUC_MS_334 | WCEUR | 1.0000 | 0.0000 | 0.0000 | 0.0000 |
| EUC_MS_335 | WCEUR | 1.0000 | 0.0000 | 0.0000 | 0.0000 |
| EUC_MS_336 | WCEUR | 1.0000 | 0.0000 | 0.0000 | 0.0000 |
| EUC_MS_345 | WCEUR | 1.0000 | 0.0000 | 0.0000 | 0.0000 |
| EUC_MS_0346 | WCEUR | 1.0000 | 0.0000 | 0.0000 | 0.0000 |
| EUC_MS_347 | WCEUR | 1.0000 | 0.0000 | 0.0000 | 0.0000 |
| EUC_MS_348 | WCEUR | 1.0000 | 0.0000 | 0.0000 | 0.0000 |
| EUC_MS_349 | WCEUR | 1.0000 | 0.0000 | 0.0000 | 0.0000 |
| EUC_MS_358 | WCEUR | 1.0000 | 0.0000 | 0.0000 | 0.0000 |
| EUC_MS_359 | WCEUR | 1.0000 | 0.0000 | 0.0000 | 0.0000 |
| EUC_MS_360 | WCEUR | 1.0000 | 0.0000 | 0.0000 | 0.0000 |
| EUC_MS_361 | WCEUR | 1.0000 | 0.0000 | 0.0000 | 0.0000 |
| EUC_MS_0362 | WCEUR | 1.0000 | 0.0000 | 0.0000 | 0.0000 |
| EUC_MS_363 | WCEUR | 1.0000 | 0.0000 | 0.0000 | 0.0000 |
| EUC_MS_365 | WCEUR | 1.0000 | 0.0000 | 0.0000 | 0.0000 |
| EUC_MS_367 | WCEUR | 1.0000 | 0.0000 | 0.0000 | 0.0000 |
| EUC_MS_370 | WCEUR | 1.0000 | 0.0000 | 0.0000 | 0.0000 |
| EUC_MS_371 | WCEUR | 1.0000 | 0.0000 | 0.0000 | 0.0000 |
| EUC_MS_381 | WCEUR | 1.0000 | 0.0000 | 0.0000 | 0.0000 |
| EUC_MS_0385 | WCEUR | 1.0000 | 0.0000 | 0.0000 | 0.0000 |
| EUC_MS_386 | WCEUR | 1.0000 | 0.0000 | 0.0000 | 0.0000 |
| EUC_MS_389 | WCEUR | 1.0000 | 0.0000 | 0.0000 | 0.0000 |
| EUC_MS_390 | WCEUR | 1.0000 | 0.0000 | 0.0000 | 0.0000 |
| EUC_MS_394 | WCEUR | 1.0000 | 0.0000 | 0.0000 | 0.0000 |
| EUC_MS_395 | WCEUR | 1.0000 | 0.0000 | 0.0000 | 0.0000 |
| EUC_MS_398 | WCEUR | 1.0000 | 0.0000 | 0.0000 | 0.0000 |
| P09_EUC_MS_1065 | WCEUR | 1.0000 | 0.0000 | 0.0000 | 0.0000 |

| code | cultivated_cluster_short | membership_probabilities_wild_cluster_short | | | |
|---|---|---|---|---|---|
| | | CAUME | SPAIN | IRTUR | SAARA |
| P09_EUC_MS_1066 | WCEUR | 1.0000 | 0.0000 | 0.0000 | 0.0000 |
| ENV_2025_03_0517 | WCEUR | 1.0000 | 0.0000 | 0.0000 | 0.0000 |
| ENV_2025_03_0040 | WCEUR | 1.0000 | 0.0000 | 0.0000 | 0.0000 |
| ENV_2025_03_0424 | WCEUR | 1.0000 | 0.0000 | 0.0000 | 0.0000 |
| ENV_2025_03_0056 | WCEUR | 1.0000 | 0.0000 | 0.0000 | 0.0000 |
| ENV_2025_03_0071 | SEEUR | 1.0000 | 0.0000 | 0.0000 | 0.0000 |
| ENV_2025_03_0161 | SEEUR | 1.0000 | 0.0000 | 0.0000 | 0.0000 |
| ENV_2025_03_0164 | SEEUR | 1.0000 | 0.0000 | 0.0000 | 0.0000 |
| ENV_2025_06_0072 | SEEUR | 1.0000 | 0.0000 | 0.0000 | 0.0000 |
| ENV_2025_03_0559 | SEEUR | 1.0000 | 0.0000 | 0.0000 | 0.0000 |
| ENV_2025_03_0560 | SEEUR | 1.0000 | 0.0000 | 0.0000 | 0.0000 |
| ENV_2025_03_0275 | SEEUR | 1.0000 | 0.0000 | 0.0000 | 0.0000 |
| ENV_2025_03_0180 | SEEUR | 1.0000 | 0.0000 | 0.0000 | 0.0000 |
| ENV_2025_03_0390 | SEEUR | 1.0000 | 0.0000 | 0.0000 | 0.0000 |
| ENV_2025_03_0183 | SEEUR | 1.0000 | 0.0000 | 0.0000 | 0.0000 |
| ENV_2025_03_0014 | SEEUR | 1.0000 | 0.0000 | 0.0000 | 0.0000 |
| ENV_2025_03_0015 | SEEUR | 1.0000 | 0.0000 | 0.0000 | 0.0000 |
| ENV_2025_06_0009 | SEEUR | 1.0000 | 0.0000 | 0.0000 | 0.0000 |
| ENV_2025_06_0016 | SEEUR | 1.0000 | 0.0000 | 0.0000 | 0.0000 |
| ENV_2025_03_0482 | SEEUR | 1.0000 | 0.0000 | 0.0000 | 0.0000 |
| ENV_2025_03_0005 | SEEUR | 1.0000 | 0.0000 | 0.0000 | 0.0000 |
| ENV_2025_03_0007 | SEEUR | 1.0000 | 0.0000 | 0.0000 | 0.0000 |
| ENV_2025_03_0393 | SEEUR | 1.0000 | 0.0000 | 0.0000 | 0.0000 |
| ENV_2025_03_0394 | SEEUR | 1.0000 | 0.0000 | 0.0000 | 0.0000 |
| ENV_2025_03_0395 | SEEUR | 1.0000 | 0.0000 | 0.0000 | 0.0000 |
| ENV_2025_03_0296 | SEEUR | 1.0000 | 0.0000 | 0.0000 | 0.0000 |
| ENV_2025_03_0297 | SEEUR | 1.0000 | 0.0000 | 0.0000 | 0.0000 |
| ENV_2025_03_0298 | SEEUR | 1.0000 | 0.0000 | 0.0000 | 0.0000 |
| ENV_2025_03_0299 | SEEUR | 1.0000 | 0.0000 | 0.0000 | 0.0000 |
| ENV_2025_03_0300 | SEEUR | 1.0000 | 0.0000 | 0.0000 | 0.0000 |
| ENV_2025_03_0301 | SEEUR | 1.0000 | 0.0000 | 0.0000 | 0.0000 |
| ENV_2025_03_0098 | SEEUR | 1.0000 | 0.0000 | 0.0000 | 0.0000 |
| ENV_2025_03_0284 | SEEUR | 1.0000 | 0.0000 | 0.0000 | 0.0000 |
| ENV_2025_03_0285 | SEEUR | 1.0000 | 0.0000 | 0.0000 | 0.0000 |
| ENV_2025_03_0286 | SEEUR | 1.0000 | 0.0000 | 0.0000 | 0.0000 |
| ENV_2025_03_0288 | SEEUR | 1.0000 | 0.0000 | 0.0000 | 0.0000 |
| ENV_2025_03_0333 | SEEUR | 1.0000 | 0.0000 | 0.0000 | 0.0000 |
| ENV_2025_04_0844 | SEEUR | 1.0000 | 0.0000 | 0.0000 | 0.0000 |
| ENV_2025_04_0250 | SEEUR | 1.0000 | 0.0000 | 0.0000 | 0.0000 |
| ENV_2025_04_0050 | SEEUR | 1.0000 | 0.0000 | 0.0000 | 0.0000 |
| ENV_2025_04_0052 | SEEUR | 1.0000 | 0.0000 | 0.0000 | 0.0000 |
| ENV_2025_04_0242 | SEEUR | 1.0000 | 0.0000 | 0.0000 | 0.0000 |
| ENV_2025_04_0210 | SEEUR | 0.9999 | 0.0000 | 0.0001 | 0.0000 |
| ENV_2025_04_0212 | SEEUR | 1.0000 | 0.0000 | 0.0000 | 0.0000 |
| ENV_2025_04_0225 | SEEUR | 1.0000 | 0.0000 | 0.0000 | 0.0000 |
| ENV_2025_04_0343 | SEEUR | 1.0000 | 0.0000 | 0.0000 | 0.0000 |
| ENV_2025_04_0344 | SEEUR | 1.0000 | 0.0000 | 0.0000 | 0.0000 |
| ENV_2025_04_0231 | SEEUR | 1.0000 | 0.0000 | 0.0000 | 0.0000 |
| ENV_2025_04_0356 | SEEUR | 1.0000 | 0.0000 | 0.0000 | 0.0000 |
| ENV_2025_04_0357 | SEEUR | 1.0000 | 0.0000 | 0.0000 | 0.0000 |
| ENV_2025_04_0524 | SEEUR | 1.0000 | 0.0000 | 0.0000 | 0.0000 |
| ENV_2025_04_0540 | SEEUR | 1.0000 | 0.0000 | 0.0000 | 0.0000 |
| ENV_2025_04_0850 | SEEUR | 1.0000 | 0.0000 | 0.0000 | 0.0000 |
| ENV_2025_04_0833 | SEEUR | 1.0000 | 0.0000 | 0.0000 | 0.0000 |

| code | cultivated_cluster_short | membership_probabilities_wild_cluster_short | | | |
|---|---|---|---|---|---|
| | | **CAUME** | **SPAIN** | **IRTUR** | **SAARA** |
| ENV_2025_04_0855 | SEEUR | 1.0000 | 0.0000 | 0.0000 | 0.0000 |
| ENV_2025_04_0616 | SEEUR | 1.0000 | 0.0000 | 0.0000 | 0.0000 |
| ENV_2025_04_0728 | SEEUR | 1.0000 | 0.0000 | 0.0000 | 0.0000 |
| ENV_2025_04_0048 | SEEUR | 1.0000 | 0.0000 | 0.0000 | 0.0000 |
| ENV_2025_04_0415 | SEEUR | 1.0000 | 0.0000 | 0.0000 | 0.0000 |
| ENV_2025_04_0043 | SEEUR | 1.0000 | 0.0000 | 0.0000 | 0.0000 |
| ENV_2025_04_0147 | SEEUR | 1.0000 | 0.0000 | 0.0000 | 0.0000 |
| ENV_2025_04_0028 | SEEUR | 1.0000 | 0.0000 | 0.0000 | 0.0000 |
| ENV_2025_04_0749 | SEEUR | 1.0000 | 0.0000 | 0.0000 | 0.0000 |
| ENV_2025_04_0240 | SEEUR | 1.0000 | 0.0000 | 0.0000 | 0.0000 |
| ENV_2025_04_0365 | SEEUR | 1.0000 | 0.0000 | 0.0000 | 0.0000 |
| ENV_2025_04_0465 | SEEUR | 1.0000 | 0.0000 | 0.0000 | 0.0000 |
| ENV_2025_04_0220 | SEEUR | 1.0000 | 0.0000 | 0.0000 | 0.0000 |
| ENV_2025_04_0577 | SEEUR | 1.0000 | 0.0000 | 0.0000 | 0.0000 |
| ENV_2025_04_0861 | SEEUR | 1.0000 | 0.0000 | 0.0000 | 0.0000 |
| ENV_2025_04_0554 | SEEUR | 1.0000 | 0.0000 | 0.0000 | 0.0000 |
| EUC_MS_004 | SEEUR | 1.0000 | 0.0000 | 0.0000 | 0.0000 |
| EUC_MS_0013 | SEEUR | 1.0000 | 0.0000 | 0.0000 | 0.0000 |
| EUC_MS_024 | SEEUR | 1.0000 | 0.0000 | 0.0000 | 0.0000 |
| EUC_MS_030 | SEEUR | 1.0000 | 0.0000 | 0.0000 | 0.0000 |
| EUC_MS_035 | SEEUR | 1.0000 | 0.0000 | 0.0000 | 0.0000 |
| EUC_MS_041 | SEEUR | 1.0000 | 0.0000 | 0.0000 | 0.0000 |
| EUC_MS_046 | SEEUR | 1.0000 | 0.0000 | 0.0000 | 0.0000 |
| EUC_MS_050 | SEEUR | 1.0000 | 0.0000 | 0.0000 | 0.0000 |
| EUC_MS_053 | SEEUR | 1.0000 | 0.0000 | 0.0000 | 0.0000 |
| EUC_MS_0056 | SEEUR | 1.0000 | 0.0000 | 0.0000 | 0.0000 |
| EUC_MS_069 | SEEUR | 1.0000 | 0.0000 | 0.0000 | 0.0000 |
| EUC_MS_083 | SEEUR | 1.0000 | 0.0000 | 0.0000 | 0.0000 |
| EUC_MS_108 | SEEUR | 1.0000 | 0.0000 | 0.0000 | 0.0000 |
| EUC_MS_0110 | SEEUR | 1.0000 | 0.0000 | 0.0000 | 0.0000 |
| EUC_MS_0111 | SEEUR | 1.0000 | 0.0000 | 0.0000 | 0.0000 |
| EUC_MS_114 | SEEUR | 0.9999 | 0.0000 | 0.0001 | 0.0000 |
| EUC_MS_117 | SEEUR | 1.0000 | 0.0000 | 0.0000 | 0.0000 |
| EUC_MS_125 | SEEUR | 1.0000 | 0.0000 | 0.0000 | 0.0000 |
| EUC_MS_0126 | SEEUR | 1.0000 | 0.0000 | 0.0000 | 0.0000 |
| EUC_MS_129 | SEEUR | 1.0000 | 0.0000 | 0.0000 | 0.0000 |
| EUC_MS_130 | SEEUR | 1.0000 | 0.0000 | 0.0000 | 0.0000 |
| EUC_MS_131 | SEEUR | 1.0000 | 0.0000 | 0.0000 | 0.0000 |
| EUC_MS_132 | SEEUR | 1.0000 | 0.0000 | 0.0000 | 0.0000 |
| EUC_MS_134 | SEEUR | 1.0000 | 0.0000 | 0.0000 | 0.0000 |
| EUC_MS_136 | SEEUR | 1.0000 | 0.0000 | 0.0000 | 0.0000 |
| EUC_MS_141 | SEEUR | 1.0000 | 0.0000 | 0.0000 | 0.0000 |
| EUC_MS_144 | SEEUR | 1.0000 | 0.0000 | 0.0000 | 0.0000 |
| EUC_MS_145 | SEEUR | 1.0000 | 0.0000 | 0.0000 | 0.0000 |
| EUC_MS_146 | SEEUR | 1.0000 | 0.0000 | 0.0000 | 0.0000 |
| EUC_MS_147 | SEEUR | 1.0000 | 0.0000 | 0.0000 | 0.0000 |
| EUC_MS_157 | SEEUR | 1.0000 | 0.0000 | 0.0000 | 0.0000 |
| EUC_MS_161 | SEEUR | 1.0000 | 0.0000 | 0.0000 | 0.0000 |
| EUC_MS_0162 | SEEUR | 1.0000 | 0.0000 | 0.0000 | 0.0000 |
| EUC_MS_164 | SEEUR | 1.0000 | 0.0000 | 0.0000 | 0.0000 |
| EUC_MS_165 | SEEUR | 1.0000 | 0.0000 | 0.0000 | 0.0000 |
| EUC_MS_166 | SEEUR | 1.0000 | 0.0000 | 0.0000 | 0.0000 |
| EUC_MS_167 | SEEUR | 1.0000 | 0.0000 | 0.0000 | 0.0000 |
| EUC_MS_168 | SEEUR | 1.0000 | 0.0000 | 0.0000 | 0.0000 |

| code | cultivated_cluster_short | membership_probabilities_wild_cluster_short | | | |
|---|---|---|---|---|---|
| | | CAUME | SPAIN | IRTUR | SAARA |
| EUC_MS_170 | SEEUR | 1.0000 | 0.0000 | 0.0000 | 0.0000 |
| EUC_MS_172 | SEEUR | 1.0000 | 0.0000 | 0.0000 | 0.0000 |
| EUC_MS_174 | SEEUR | 1.0000 | 0.0000 | 0.0000 | 0.0000 |
| EUC_MS_175 | SEEUR | 1.0000 | 0.0000 | 0.0000 | 0.0000 |
| EUC_MS_176 | SEEUR | 1.0000 | 0.0000 | 0.0000 | 0.0000 |
| EUC_MS_179 | SEEUR | 1.0000 | 0.0000 | 0.0000 | 0.0000 |
| EUC_MS_180 | SEEUR | 1.0000 | 0.0000 | 0.0000 | 0.0000 |
| EUC_MS_181 | SEEUR | 1.0000 | 0.0000 | 0.0000 | 0.0000 |
| EUC_MS_182 | SEEUR | 1.0000 | 0.0000 | 0.0000 | 0.0000 |
| EUC_MS_211 | SEEUR | 1.0000 | 0.0000 | 0.0000 | 0.0000 |
| EUC_MS_216 | SEEUR | 1.0000 | 0.0000 | 0.0000 | 0.0000 |
| EUC_MS_217 | SEEUR | 1.0000 | 0.0000 | 0.0000 | 0.0000 |
| EUC_MS_218 | SEEUR | 1.0000 | 0.0000 | 0.0000 | 0.0000 |
| EUC_MS_220 | SEEUR | 1.0000 | 0.0000 | 0.0000 | 0.0000 |
| EUC_MS_2205 | SEEUR | 1.0000 | 0.0000 | 0.0000 | 0.0000 |
| EUC_MS_221 | SEEUR | 1.0000 | 0.0000 | 0.0000 | 0.0000 |
| EUC_MS_2213 | SEEUR | 1.0000 | 0.0000 | 0.0000 | 0.0000 |
| EUC_MS_2215 | SEEUR | 1.0000 | 0.0000 | 0.0000 | 0.0000 |
| EUC_MS_2217 | SEEUR | 1.0000 | 0.0000 | 0.0000 | 0.0000 |
| EUC_MS_222 | SEEUR | 1.0000 | 0.0000 | 0.0000 | 0.0000 |
| EUC_MS_2235 | SEEUR | 1.0000 | 0.0000 | 0.0000 | 0.0000 |
| EUC_MS_2238 | SEEUR | 1.0000 | 0.0000 | 0.0000 | 0.0000 |
| EUC_MS_224 | SEEUR | 1.0000 | 0.0000 | 0.0000 | 0.0000 |
| EUC_MS_2240 | SEEUR | 1.0000 | 0.0000 | 0.0000 | 0.0000 |
| EUC_MS_225 | SEEUR | 1.0000 | 0.0000 | 0.0000 | 0.0000 |
| EUC_MS_226 | SEEUR | 1.0000 | 0.0000 | 0.0000 | 0.0000 |
| EUC_MS_227 | SEEUR | 1.0000 | 0.0000 | 0.0000 | 0.0000 |
| EUC_MS_229 | SEEUR | 1.0000 | 0.0000 | 0.0000 | 0.0000 |
| EUC_MS_230 | SEEUR | 1.0000 | 0.0000 | 0.0000 | 0.0000 |
| EUC_MS_231 | SEEUR | 1.0000 | 0.0000 | 0.0000 | 0.0000 |
| EUC_MS_232 | SEEUR | 1.0000 | 0.0000 | 0.0000 | 0.0000 |
| EUC_MS_233 | SEEUR | 1.0000 | 0.0000 | 0.0000 | 0.0000 |
| EUC_MS_234 | SEEUR | 1.0000 | 0.0000 | 0.0000 | 0.0000 |
| EUC_MS_235 | SEEUR | 1.0000 | 0.0000 | 0.0000 | 0.0000 |
| EUC_MS_237 | SEEUR | 1.0000 | 0.0000 | 0.0000 | 0.0000 |
| EUC_MS_238 | SEEUR | 1.0000 | 0.0000 | 0.0000 | 0.0000 |
| EUC_MS_239 | SEEUR | 1.0000 | 0.0000 | 0.0000 | 0.0000 |
| EUC_MS_240 | SEEUR | 1.0000 | 0.0000 | 0.0000 | 0.0000 |
| EUC_MS_244 | SEEUR | 1.0000 | 0.0000 | 0.0000 | 0.0000 |
| EUC_MS_245 | SEEUR | 1.0000 | 0.0000 | 0.0000 | 0.0000 |
| EUC_MS_2582 | SEEUR | 1.0000 | 0.0000 | 0.0000 | 0.0000 |
| EUC_MS_2588 | SEEUR | 1.0000 | 0.0000 | 0.0000 | 0.0000 |
| EUC_MS_2598 | SEEUR | 1.0000 | 0.0000 | 0.0000 | 0.0000 |
| EUC_MS_2599 | SEEUR | 1.0000 | 0.0000 | 0.0000 | 0.0000 |
| EUC_MS_2600 | SEEUR | 1.0000 | 0.0000 | 0.0000 | 0.0000 |
| EUC_MS_2601 | SEEUR | 1.0000 | 0.0000 | 0.0000 | 0.0000 |
| EUC_MS_2602 | SEEUR | 1.0000 | 0.0000 | 0.0000 | 0.0000 |
| EUC_MS_2603 | SEEUR | 1.0000 | 0.0000 | 0.0000 | 0.0000 |
| EUC_MS_2604 | SEEUR | 1.0000 | 0.0000 | 0.0000 | 0.0000 |
| EUC_MS_2605 | SEEUR | 1.0000 | 0.0000 | 0.0000 | 0.0000 |
| EUC_MS_2606 | SEEUR | 1.0000 | 0.0000 | 0.0000 | 0.0000 |
| EUC_MS_2607 | SEEUR | 1.0000 | 0.0000 | 0.0000 | 0.0000 |
| EUC_MS_2608 | SEEUR | 1.0000 | 0.0000 | 0.0000 | 0.0000 |
| EUC_MS_301 | SEEUR | 1.0000 | 0.0000 | 0.0000 | 0.0000 |

| code | cultivated_cluster_short | membership_probabilities_wild_cluster_short | | | |
| --- | --- | --- | --- | --- | --- |
| | | CAUME | SPAIN | IRTUR | SAARA |
| EUC_MS_302 | SEEUR | 1.0000 | 0.0000 | 0.0000 | 0.0000 |
| EUC_MS_304 | SEEUR | 1.0000 | 0.0000 | 0.0000 | 0.0000 |
| EUC_MS_305 | SEEUR | 1.0000 | 0.0000 | 0.0000 | 0.0000 |
| EUC_MS_306 | SEEUR | 1.0000 | 0.0000 | 0.0000 | 0.0000 |
| EUC_MS_307 | SEEUR | 1.0000 | 0.0000 | 0.0000 | 0.0000 |
| EUC_MS_327 | SEEUR | 1.0000 | 0.0000 | 0.0000 | 0.0000 |
| EUC_MS_328 | SEEUR | 1.0000 | 0.0000 | 0.0000 | 0.0000 |
| EUC_MS_329 | SEEUR | 1.0000 | 0.0000 | 0.0000 | 0.0000 |
| EUC_MS_337 | SEEUR | 1.0000 | 0.0000 | 0.0000 | 0.0000 |
| EUC_MS_338 | SEEUR | 1.0000 | 0.0000 | 0.0000 | 0.0000 |
| EUC_MS_340 | SEEUR | 1.0000 | 0.0000 | 0.0000 | 0.0000 |
| EUC_MS_344 | SEEUR | 1.0000 | 0.0000 | 0.0000 | 0.0000 |
| EUC_MS_350 | SEEUR | 1.0000 | 0.0000 | 0.0000 | 0.0000 |
| EUC_MS_351 | SEEUR | 1.0000 | 0.0000 | 0.0000 | 0.0000 |
| EUC_MS_352 | SEEUR | 1.0000 | 0.0000 | 0.0000 | 0.0000 |
| EUC_MS_356 | SEEUR | 1.0000 | 0.0000 | 0.0000 | 0.0000 |
| EUC_MS_357 | SEEUR | 1.0000 | 0.0000 | 0.0000 | 0.0000 |
| EUC_MS_366 | SEEUR | 1.0000 | 0.0000 | 0.0000 | 0.0000 |
| EUC_MS_372 | SEEUR | 1.0000 | 0.0000 | 0.0000 | 0.0000 |
| EUC_MS_375 | SEEUR | 1.0000 | 0.0000 | 0.0000 | 0.0000 |
| EUC_MS_0382 | SEEUR | 1.0000 | 0.0000 | 0.0000 | 0.0000 |
| EUC_MS_383 | SEEUR | 0.9997 | 0.0000 | 0.0003 | 0.0000 |
| EUC_MS_388 | SEEUR | 1.0000 | 0.0000 | 0.0000 | 0.0000 |
| EUC_MS_391 | SEEUR | 1.0000 | 0.0000 | 0.0000 | 0.0000 |
| EUC_MS_392 | SEEUR | 1.0000 | 0.0000 | 0.0000 | 0.0000 |
| EUC_MS_397 | SEEUR | 1.0000 | 0.0000 | 0.0000 | 0.0000 |
| ENV_2025_03_0187 | SEEUR | 1.0000 | 0.0000 | 0.0000 | 0.0000 |
| ENV_2025_03_0472 | SEEUR | 1.0000 | 0.0000 | 0.0000 | 0.0000 |
| ENV_2025_03_0091 | SEEUR | 1.0000 | 0.0000 | 0.0000 | 0.0000 |
| ENV_2025_03_0528 | SEEUR | 1.0000 | 0.0000 | 0.0000 | 0.0000 |
| ENV_2025_06_0035 | SEEUR | 1.0000 | 0.0000 | 0.0000 | 0.0000 |
| ENV_2025_06_0040 | SEEUR | 1.0000 | 0.0000 | 0.0000 | 0.0000 |
| ENV_2025_03_0425 | SEEUR | 1.0000 | 0.0000 | 0.0000 | 0.0000 |
| ENV_2025_03_0036 | SEEUR | 1.0000 | 0.0000 | 0.0000 | 0.0000 |
| ENV_2025_03_0038 | SEEUR | 1.0000 | 0.0000 | 0.0000 | 0.0000 |
| ENV_2025_03_0039 | SEEUR | 1.0000 | 0.0000 | 0.0000 | 0.0000 |
| ENV_2025_06_0041 | SEEUR | 1.0000 | 0.0000 | 0.0000 | 0.0000 |
| ENV_2025_06_0042 | SEEUR | 1.0000 | 0.0000 | 0.0000 | 0.0000 |
| ENV_2025_03_0044 | SEEUR | 1.0000 | 0.0000 | 0.0000 | 0.0000 |
| ENV_2025_03_0045 | SEEUR | 1.0000 | 0.0000 | 0.0000 | 0.0000 |
| ENV_2025_03_0422 | SEEUR | 0.9753 | 0.0000 | 0.0246 | 0.0001 |
| ENV_2025_06_0053 | SEEUR | 1.0000 | 0.0000 | 0.0000 | 0.0000 |
| ENV_2025_06_0054 | SEEUR | 1.0000 | 0.0000 | 0.0000 | 0.0000 |
| ENV_2025_06_0055 | SEEUR | 1.0000 | 0.0000 | 0.0000 | 0.0000 |
| ENV_2025_06_0056 | SEEUR | 1.0000 | 0.0000 | 0.0000 | 0.0000 |
| ENV_2025_03_0154 | SEEUR | 1.0000 | 0.0000 | 0.0000 | 0.0000 |
| ENV_2025_03_0087 | SEEUR | 1.0000 | 0.0000 | 0.0000 | 0.0000 |
| ENV_2025_03_0495 | SCAND | 1.0000 | 0.0000 | 0.0000 | 0.0000 |
| ENV_2025_03_0181 | SCAND | 1.0000 | 0.0000 | 0.0000 | 0.0000 |
| ENV_2025_03_0385 | SCAND | 1.0000 | 0.0000 | 0.0000 | 0.0000 |
| ENV_2025_06_0003 | SCAND | 1.0000 | 0.0000 | 0.0000 | 0.0000 |
| ENV_2025_06_0005 | SCAND | 1.0000 | 0.0000 | 0.0000 | 0.0000 |
| ENV_2025_03_0400 | SCAND | 1.0000 | 0.0000 | 0.0000 | 0.0000 |
| ENV_2025_04_0246 | SCAND | 1.0000 | 0.0000 | 0.0000 | 0.0000 |

| code | cultivated_cluster_short | membership_probabilities_wild_cluster_short | | | |
|---|---|---|---|---|---|
| | | **CAUME** | **SPAIN** | **IRTUR** | **SAARA** |
| ENV_2025_04_0236 | SCAND | 1.0000 | 0.0000 | 0.0000 | 0.0000 |
| EUC_MS_054 | SCAND | 1.0000 | 0.0000 | 0.0000 | 0.0000 |
| EUC_MS_112 | SCAND | 1.0000 | 0.0000 | 0.0000 | 0.0000 |
| EUC_MS_2583 | SCAND | 1.0000 | 0.0000 | 0.0000 | 0.0000 |
| ENV_2025_03_0186 | SCAND | 1.0000 | 0.0000 | 0.0000 | 0.0000 |
| ENV_2025_03_0188 | SCAND | 1.0000 | 0.0000 | 0.0000 | 0.0000 |
| ENV_2025_03_0189 | SCAND | 1.0000 | 0.0000 | 0.0000 | 0.0000 |
| ENV_2025_03_0190 | SCAND | 1.0000 | 0.0000 | 0.0000 | 0.0000 |
| ENV_2025_03_0192 | SCAND | 1.0000 | 0.0000 | 0.0000 | 0.0000 |
| ENV_2025_03_0265 | SCAND | 1.0000 | 0.0000 | 0.0000 | 0.0000 |
| ENV_2025_03_0266 | SCAND | 1.0000 | 0.0000 | 0.0000 | 0.0000 |
| ENV_2025_03_0267 | SCAND | 1.0000 | 0.0000 | 0.0000 | 0.0000 |
| ENV_2025_03_0268 | SCAND | 1.0000 | 0.0000 | 0.0000 | 0.0000 |
| ENV_2025_03_0269 | SCAND | 1.0000 | 0.0000 | 0.0000 | 0.0000 |
| ENV_2025_03_0270 | SCAND | 1.0000 | 0.0000 | 0.0000 | 0.0000 |
| ENV_2025_03_0271 | SCAND | 1.0000 | 0.0000 | 0.0000 | 0.0000 |
| ENV_2025_03_0272 | SCAND | 1.0000 | 0.0000 | 0.0000 | 0.0000 |
| ENV_2025_03_0361 | SCAND | 1.0000 | 0.0000 | 0.0000 | 0.0000 |
| ENV_2025_03_0362 | SCAND | 1.0000 | 0.0000 | 0.0000 | 0.0000 |
| ENV_2025_03_0363 | SCAND | 1.0000 | 0.0000 | 0.0000 | 0.0000 |
| ENV_2025_03_0364 | SCAND | 1.0000 | 0.0000 | 0.0000 | 0.0000 |
| ENV_2025_03_0365 | SCAND | 1.0000 | 0.0000 | 0.0000 | 0.0000 |
| ENV_2025_03_0366 | SCAND | 1.0000 | 0.0000 | 0.0000 | 0.0000 |
| ENV_2025_03_0367 | SCAND | 1.0000 | 0.0000 | 0.0000 | 0.0000 |
| ENV_2025_03_0368 | SCAND | 1.0000 | 0.0000 | 0.0000 | 0.0000 |
| ENV_2025_03_0569 | SCAND | 1.0000 | 0.0000 | 0.0000 | 0.0000 |
| ENV_2025_03_0570 | SCAND | 1.0000 | 0.0000 | 0.0000 | 0.0000 |
| ENV_2025_03_0571 | SCAND | 1.0000 | 0.0000 | 0.0000 | 0.0000 |
| ENV_2025_03_0572 | SCAND | 1.0000 | 0.0000 | 0.0000 | 0.0000 |
| ENV_2025_03_0573 | SCAND | 1.0000 | 0.0000 | 0.0000 | 0.0000 |
| ENV_2025_03_0574 | SCAND | 1.0000 | 0.0000 | 0.0000 | 0.0000 |
| ENV_2025_03_0575 | SCAND | 1.0000 | 0.0000 | 0.0000 | 0.0000 |
| ENV_2025_03_0576 | SCAND | 1.0000 | 0.0000 | 0.0000 | 0.0000 |
| ENV_2025_03_0449 | SCAND | 1.0000 | 0.0000 | 0.0000 | 0.0000 |
| ENV_2025_03_0450 | SCAND | 1.0000 | 0.0000 | 0.0000 | 0.0000 |
| ENV_2025_03_0451 | SCAND | 1.0000 | 0.0000 | 0.0000 | 0.0000 |
| ENV_2025_03_0452 | SCAND | 1.0000 | 0.0000 | 0.0000 | 0.0000 |
| ENV_2025_03_0453 | SCAND | 1.0000 | 0.0000 | 0.0000 | 0.0000 |
| ENV_2025_03_0454 | SCAND | 1.0000 | 0.0000 | 0.0000 | 0.0000 |
| ENV_2025_03_0455 | SCAND | 1.0000 | 0.0000 | 0.0000 | 0.0000 |
| ENV_2025_03_0456 | SCAND | 1.0000 | 0.0000 | 0.0000 | 0.0000 |
| ENV_2025_03_0561 | SCAND | 1.0000 | 0.0000 | 0.0000 | 0.0000 |
| ENV_2025_03_0562 | SCAND | 1.0000 | 0.0000 | 0.0000 | 0.0000 |
| ENV_2025_03_0563 | SCAND | 1.0000 | 0.0000 | 0.0000 | 0.0000 |
| ENV_2025_03_0564 | SCAND | 1.0000 | 0.0000 | 0.0000 | 0.0000 |
| ENV_2025_03_0149 | SCAND | 1.0000 | 0.0000 | 0.0000 | 0.0000 |
| ENV_2025_03_0062 | SCAND | 1.0000 | 0.0000 | 0.0000 | 0.0000 |
| ENV_2025_03_0076 | SCAND | 1.0000 | 0.0000 | 0.0000 | 0.0000 |
| ENV_2025_03_0277 | SAMER | 1.0000 | 0.0000 | 0.0000 | 0.0000 |
| ENV_2025_03_0278 | SAMER | 0.9999 | 0.0000 | 0.0000 | 0.0001 |
| ENV_2025_03_0279 | SAMER | 1.0000 | 0.0000 | 0.0000 | 0.0000 |
| ENV_2025_03_0280 | SAMER | 1.0000 | 0.0000 | 0.0000 | 0.0000 |
| ENV_2025_03_0107 | SAMER | 1.0000 | 0.0000 | 0.0000 | 0.0000 |
| ENV_2025_03_0486 | SAMER | 1.0000 | 0.0000 | 0.0000 | 0.0000 |

| code | cultivated_cluster_short | membership_probabilities_wild_cluster_short | | | |
| --- | --- | --- | --- | --- | --- |
| | | CAUME | SPAIN | IRTUR | SAARA |
| ENV_2025_03_0488 | SAMER | 1.0000 | 0.0000 | 0.0000 | 0.0000 |
| ENV_2025_03_0001 | SAMER | 1.0000 | 0.0000 | 0.0000 | 0.0000 |
| ENV_2025_06_0004 | SAMER | 1.0000 | 0.0000 | 0.0000 | 0.0000 |
| ENV_2025_06_0006 | SAMER | 1.0000 | 0.0000 | 0.0000 | 0.0000 |
| ENV_2025_03_0101 | SAMER | 1.0000 | 0.0000 | 0.0000 | 0.0000 |
| ENV_2025_03_0018 | SAMER | 1.0000 | 0.0000 | 0.0000 | 0.0000 |
| ENV_2025_04_0765 | SAMER | 1.0000 | 0.0000 | 0.0000 | 0.0000 |
| ENV_2025_04_0845 | SAMER | 1.0000 | 0.0000 | 0.0000 | 0.0000 |
| ENV_2025_04_0407 | SAMER | 1.0000 | 0.0000 | 0.0000 | 0.0000 |
| ENV_2025_04_0408 | SAMER | 1.0000 | 0.0000 | 0.0000 | 0.0000 |
| ENV_2025_04_0049 | SAMER | 0.9974 | 0.0000 | 0.0000 | 0.0026 |
| ENV_2025_04_0159 | SAMER | 1.0000 | 0.0000 | 0.0000 | 0.0000 |
| ENV_2025_04_0216 | SAMER | 1.0000 | 0.0000 | 0.0000 | 0.0000 |
| ENV_2025_04_0373 | SAMER | 1.0000 | 0.0000 | 0.0000 | 0.0000 |
| ENV_2025_04_0374 | SAMER | 0.9999 | 0.0000 | 0.0000 | 0.0001 |
| ENV_2025_04_0460 | SAMER | 1.0000 | 0.0000 | 0.0000 | 0.0000 |
| ENV_2025_04_0544 | SAMER | 1.0000 | 0.0000 | 0.0000 | 0.0000 |
| ENV_2025_04_0668 | SAMER | 1.0000 | 0.0000 | 0.0000 | 0.0000 |
| ENV_2025_04_0669 | SAMER | 1.0000 | 0.0000 | 0.0000 | 0.0000 |
| ENV_2025_04_0851 | SAMER | 1.0000 | 0.0000 | 0.0000 | 0.0000 |
| ENV_2025_04_0853 | SAMER | 1.0000 | 0.0000 | 0.0000 | 0.0000 |
| ENV_2025_04_0266 | SAMER | 1.0000 | 0.0000 | 0.0000 | 0.0000 |
| ENV_2025_04_0721 | SAMER | 1.0000 | 0.0000 | 0.0000 | 0.0000 |
| ENV_2025_04_0041 | SAMER | 1.0000 | 0.0000 | 0.0000 | 0.0000 |
| ENV_2025_04_0146 | SAMER | 1.0000 | 0.0000 | 0.0000 | 0.0000 |
| ENV_2025_04_0148 | SAMER | 0.9997 | 0.0000 | 0.0000 | 0.0003 |
| ENV_2025_04_0131 | SAMER | 1.0000 | 0.0000 | 0.0000 | 0.0000 |
| ENV_2025_04_0468 | SAMER | 1.0000 | 0.0000 | 0.0000 | 0.0000 |
| ENV_2025_04_0550 | SAMER | 1.0000 | 0.0000 | 0.0000 | 0.0000 |
| ENV_2025_04_0552 | SAMER | 1.0000 | 0.0000 | 0.0000 | 0.0000 |
| ENV_2025_04_0480 | SAMER | 1.0000 | 0.0000 | 0.0000 | 0.0000 |
| ENV_2025_04_0553 | SAMER | 1.0000 | 0.0000 | 0.0000 | 0.0000 |
| ENV_2025_04_0557 | SAMER | 1.0000 | 0.0000 | 0.0000 | 0.0000 |
| EUC_MS_1034 | SAMER | 1.0000 | 0.0000 | 0.0000 | 0.0000 |
| EUC_MS_2597 | SAMER | 0.9996 | 0.0000 | 0.0000 | 0.0004 |
| EUC_MS_396 | SAMER | 1.0000 | 0.0000 | 0.0000 | 0.0000 |
| P04_EUC_MS_1034 | SAMER | 1.0000 | 0.0000 | 0.0000 | 0.0000 |
| ENV_2025_03_0335 | SAMER | 0.9999 | 0.0000 | 0.0000 | 0.0000 |
| ENV_2025_06_0036 | SAMER | 1.0000 | 0.0000 | 0.0000 | 0.0000 |
| ENV_2025_03_0426 | SAMER | 1.0000 | 0.0000 | 0.0000 | 0.0000 |
| ENV_2025_03_0326 | SAMER | 1.0000 | 0.0000 | 0.0000 | 0.0000 |
| ENV_2025_03_0037 | SAMER | 1.0000 | 0.0000 | 0.0000 | 0.0000 |
| ENV_2025_06_0046 | SAMER | 1.0000 | 0.0000 | 0.0000 | 0.0000 |
| ENV_2025_03_0041 | SAMER | 1.0000 | 0.0000 | 0.0000 | 0.0000 |
| ENV_2025_03_0048 | SAMER | 1.0000 | 0.0000 | 0.0000 | 0.0000 |
| ENV_2025_03_0417 | SAMER | 1.0000 | 0.0000 | 0.0000 | 0.0000 |
| ENV_2025_03_0419 | SAMER | 1.0000 | 0.0000 | 0.0000 | 0.0000 |
| ENV_2025_06_0049 | SAMER | 1.0000 | 0.0000 | 0.0000 | 0.0000 |
| ENV_2025_06_0050 | SAMER | 1.0000 | 0.0000 | 0.0000 | 0.0000 |
| ENV_2025_06_0051 | SAMER | 1.0000 | 0.0000 | 0.0000 | 0.0000 |
| ENV_2025_06_0052 | SAMER | 1.0000 | 0.0000 | 0.0000 | 0.0000 |
| ENV_2025_03_0439 | SAMER | 0.9998 | 0.0000 | 0.0000 | 0.0002 |
| ENV_2025_03_0440 | SAMER | 1.0000 | 0.0000 | 0.0000 | 0.0000 |
| ENV_2025_03_0345 | SAMER | 1.0000 | 0.0000 | 0.0000 | 0.0000 |

| code | cultivated_cluster_short | membership_probabilities_wild_cluster_short | | | |
|---|---|---|---|---|---|
| | | CAUME | SPAIN | IRTUR | SAARA |
| ENV_2025_03_0346 | SAMER | 1.0000 | 0.0000 | 0.0000 | 0.0000 |
| ENV_2025_03_0347 | SAMER | 1.0000 | 0.0000 | 0.0000 | 0.0000 |
| ENV_2025_03_0348 | SAMER | 1.0000 | 0.0000 | 0.0000 | 0.0000 |
| ENV_2025_03_0349 | SAMER | 1.0000 | 0.0000 | 0.0000 | 0.0000 |
| ENV_2025_03_0350 | SAMER | 1.0000 | 0.0000 | 0.0000 | 0.0000 |
| ENV_2025_03_0155 | SAMER | 1.0000 | 0.0000 | 0.0000 | 0.0000 |
| ENV_2025_03_0156 | SAMER | 1.0000 | 0.0000 | 0.0000 | 0.0000 |
| ENV_2025_03_0157 | SAMER | 1.0000 | 0.0000 | 0.0000 | 0.0000 |
| ENV_2025_03_0159 | SAMER | 0.9999 | 0.0000 | 0.0000 | 0.0001 |
| ENV_2025_03_0160 | SAMER | 1.0000 | 0.0000 | 0.0000 | 0.0000 |
| ENV_2025_06_0058 | SAMER | 1.0000 | 0.0000 | 0.0000 | 0.0000 |
| ENV_2025_03_0150 | SAMER | 1.0000 | 0.0000 | 0.0000 | 0.0000 |
| ENV_2025_03_0152 | SAMER | 1.0000 | 0.0000 | 0.0000 | 0.0000 |
| ENV_2025_03_0241 | SAMER | 1.0000 | 0.0000 | 0.0000 | 0.0000 |
| ENV_2025_03_0242 | SAMER | 1.0000 | 0.0000 | 0.0000 | 0.0000 |
| ENV_2025_03_0243 | SAMER | 1.0000 | 0.0000 | 0.0000 | 0.0000 |
| ENV_2025_03_0244 | SAMER | 1.0000 | 0.0000 | 0.0000 | 0.0000 |
| ENV_2025_03_0247 | SAMER | 1.0000 | 0.0000 | 0.0000 | 0.0000 |
| ENV_2025_03_0248 | SAMER | 1.0000 | 0.0000 | 0.0000 | 0.0000 |
| ENV_2025_03_0441 | SAMER | 1.0000 | 0.0000 | 0.0000 | 0.0000 |
| ENV_2025_03_0442 | SAMER | 1.0000 | 0.0000 | 0.0000 | 0.0000 |
| ENV_2025_03_0443 | SAMER | 1.0000 | 0.0000 | 0.0000 | 0.0000 |
| ENV_2025_03_0444 | SAMER | 1.0000 | 0.0000 | 0.0000 | 0.0000 |
| ENV_2025_03_0445 | SAMER | 1.0000 | 0.0000 | 0.0000 | 0.0000 |
| ENV_2025_03_0446 | SAMER | 1.0000 | 0.0000 | 0.0000 | 0.0000 |
| ENV_2025_03_0447 | SAMER | 1.0000 | 0.0000 | 0.0000 | 0.0000 |
| ENV_2025_03_0448 | SAMER | 1.0000 | 0.0000 | 0.0000 | 0.0000 |
| ENV_2025_03_0249 | SAMER | 0.9979 | 0.0000 | 0.0000 | 0.0021 |
| ENV_2025_03_0250 | SAMER | 1.0000 | 0.0000 | 0.0000 | 0.0000 |
| ENV_2025_03_0251 | SAMER | 1.0000 | 0.0000 | 0.0000 | 0.0000 |
| ENV_2025_03_0252 | SAMER | 1.0000 | 0.0000 | 0.0000 | 0.0000 |
| ENV_2025_03_0254 | SAMER | 0.9997 | 0.0000 | 0.0000 | 0.0003 |
| ENV_2025_03_0255 | SAMER | 0.9996 | 0.0000 | 0.0000 | 0.0004 |
| ENV_2025_03_0461 | SAMER | 1.0000 | 0.0000 | 0.0000 | 0.0000 |

**Supplementary Table 8 | Comparison of alternative demographic models for wild *sativa* clusters.** The best-supported model is highlighted in blue.

| model | Log(L) | k | AIC | Δi | AIC weight | $N_{IRTUR}$ | $N_{SAARA}$ | $N_{SPAIN}$ | $N_{CAUME}$ | $N_{ANCES}$ | $T_{SAARA}$ | $T_{SPAIN}$ | $T_{IRTUR}$ | $T_{CAUME}$ | $T_{MIG}$ | $α_{MIG}$ |
|---|---|---|---|---|---|---|---|---|---|---|---|---|---|---|---|---|
| 01 | -289879.385 | 8 | 1334959.9 | 710.421184 | 5.42E-155 | 154632 | 20384 | 61086 | 479070 | 1170311 | 2344 | 3163 | 6600 | - | - | - |
| 02 | -289965.047 | 8 | 1335354.39 | 1104.90927 | 1.18E-240 | 259399 | 34526 | 43711 | 77868 | 640667 | 3924 | 1799 | - | 3058 | - | - |
| 03 | -289925.882 | 8 | 1335174.03 | 924.547782 | 1.73E-201 | 292546 | 18949 | 100093 | 217127 | 723556 | 2017 | 4054 | - | 7302 | - | - |
| **04** | **-289725.119** | **8** | **1334249.48** | **0** | **1** | **63334** | **11139** | **44809** | **552428** | **1283070** | **1028** | **2078** | **3865** | **-** | **-** | **-** |
| 05 | -289868.987 | 8 | 1334912.02 | 662.536624 | 1.36E-144 | 57643 | 12549 | 29471 | 353525 | 769268 | 1564 | 1451 | 2696 | - | - | - |
| 06 | -289941.61 | 8 | 1335246.46 | 996.977899 | 3.23E-217 | 208685 | 15211 | 36289 | 238734 | 515582 | 1792 | 1738 | - | 5654 | - | - |
| 07 | -289902.713 | 10 | 1335071.33 | 821.850594 | 3.45E-179 | 560258 | 31904 | 85137 | 296610 | 1380514 | 4997 | 2974 | - | 13268 | 3619[a] | 0.4427[a] |
| 08 | -289885.043 | 10 | 1334989.96 | 740.477237 | 1.61E-161 | 294263 | 15081 | 27068 | 297879 | 725602 | 1671 | 1263 | - | 10170 | 1106[b] | 0.252[b] |
| 09 | -289862.592 | 12 | 1334890.57 | 641.086561 | 6.16E-140 | 283921 | 9321 | 21190 | 193760 | 697201 | 1302 | 1092 | - | 8168 | 1031[a]/1054[b] | 0.397[a]/0.412[b] |

Log(L): maximum composite log10-likelihood of the data given the model;

k: number of estimated parameters;

AIC: Akaike information criterion;

Δi: AIC difference between model i and the model with minimum AIC (Δi < 2 indicates substantial empirical support; Burnham & Anderson, 2002);

AIC weight: relative support for each model, normalized so that weights sum to 1;

N[cluster] and T[cluster]: effective population size and divergence/event time associated with each cluster, respectively;

N[ANCES]: ancestral population size;

TMIG and αMIG: timing and corresponding proportion of migrants, respectively, for discrete migration events ([a]from CAUME to SAARA, [b]from SAARA to SPAIN);

Population sizes are given as numbers of individuals, divergence/event times in generations.

Cluster abbreviations are as in **Figure 2**.

**Supplementary Table 9 | Comparison of alternative demographic models for the origin of cultivated *sativa*.** The best-supported model is highlighted in blue.

| model | Log(L) | k | AIC | Δi | AIC weight | $N_{ANCES}$ | $N_{CAUME}$ | $N_{IRTUR}$ | $N_{SAARA}$ | $N_{SPAIN}$ | $N_{EURAM}$ | $N_{CANEA}$ | $N_{SAMEA}$ |
|---|---|---|---|---|---|---|---|---|---|---|---|---|---|
| **Single-origin** | **-3152361.66** | **26** | **6304775.31** | **0** | **1** | **1948906** | **983388** | **221612** | **55154** | **56697** | **707865** | **79639** | **61351** |
| Two-origin | -3152467.89 | 28 | 6304991.78 | 216.464132 | 9.89E-48 | 1933703 | 987464 | 242686 | 69845 | 61883 | 699994 | 813681 | 89006 |
| Three-origin | -3153079.69 | 32 | 6306223.39 | 1448.07627 | 3.58E-315 | 1943716 | 981015 | 274384 | 131669 | 64951 | 799685 | 902449 | 689492 |

| model | $N_{EASIA}$ | $T_{IRTUR}$ | $T_{SAARA}$ | $T_{SPAIN}$ | $T_{EURAM}$ | $T_{CANEA}$ | $T_{SAMEA}$ | $T_{EASIA}$ | $α_{MIG}$ | $T_{MIG}$ |
|---|---|---|---|---|---|---|---|---|---|---|
| **Single-origin** | **66167** | **4287** | **1380** | **669** | **1202** | **1233** | **1092** | **1553** | **0.481[a]/0.401[b]/0.488[c]** | **557[a]/793[b]/133[c]** |
| Two-origin | 49590 | 4796 | 1748 | 669 | 1230 | 1323 | 1365 | 1237 | 0.404[d]/0.473[c] | 453[d]/194[c] |
| Three-origin | 42522 | 5421 | 3496 | 669 | 1137 | 1050 | 1112 | 1054 | 0.421[d]/0.144[e] | 323[d]/551[e] |

| model | $T_{DOME1}$ | $T_{DOME2}$ | $T_{DOME3}$ | $N_{DOM\_ANC1}$ | $N_{DOM\_ANC2}$ | $N_{DOM\_ANC3}$ | $T_{BOTDOM1}$ | $T_{BOTDOM2}$ | $T_{BOTDOM3}$ | $N_{BOTDOM1}$ | $N_{BOTDOM2}$ | $N_{BOTDOM3}$ |
|---|---|---|---|---|---|---|---|---|---|---|---|---|
| **Single-origin** | **3017** | **-** | **-** | **681597** | **-** | **-** | **2790** | **-** | **-** | **230** | **-** | **-** |
| Two-origin | 3130 | 2575 | - | 789101 | 683433 | - | 2554 | 2382 | - | 210 | 664 | - |
| Three-origin | 2935 | 2426 | 2471 | 538079 | 792694 | 651891 | 2360 | 2113 | 2306 | 341 | 347 | 291 |

Log(L): maximum composite log10-likelihood of the data given the model;
k: number of estimated parameters;
AIC: Akaike information criterion;
Δi: AIC difference between model i and the model with minimum AIC (Δi < 2 indicates substantial empirical support; Burnham & Anderson, 2002);
AIC weight: relative support for each model, normalized so that weights sum to 1;
N[cluster] and T[cluster]: effective population size and divergence/event time associated with each cluster, respectively;
NANCES: ancestral population size;
N[DOM_ANC1–3] and T[DOMES1–3]: effective population sizes of ancestral domesticated lineages and timing of domestication events, respectively;
T[a-e]MIG and α[a-e]MIG: timing and corresponding proportion of migrants, respectively, for discrete migration events ([a]from IRTUR to CANEA, [b]from IRTUR to EASIA, cfrom SAARA to SAMEA, dfrom CAUME to EASIA, efrom CAUME to SAMEA);
N[BOTDOM1-3] and T[BOTDOM1-3]: effective population size during, and timing of, severe one-generation bottlenecks occurring within the ancestral domesticated lineages, respectively.
Population sizes are given as numbers of individuals, divergence/event times in generations.
Cluster abbreviations are as in **Figure 2**.

**Supplementary Table 10 | Maximum-likelihood point estimates and 95% confidence intervals for demographic parameters of the best-supported cultivated *sativa* model.** Parameter definitions are as in **Supplementary Table 9**.

| Type | Parameter | Point_estimate | CI95_lower | CI95_upper |
|---|---|---|---|---|
| Effective population sizes | $N_{ANCES}$ | 477576 | 442537 | 485027 |
| | $N_{CAUME}$ | 243124 | 231413 | 246873 |
| | $N_{EURAM}$ | 178665 | 56329 | 208910 |
| | $N_{ANCDOM1}$ | 161419 | 61511 | 208247 |
| | $N_{SPAIN}$ | 64965 | 39952 | 64965 |
| | $N_{IRTUR}$ | 61298 | 45709 | 66943 |
| | $N_{CANEA}$ | 35956 | 11684 | 48455 |
| | $N_{EASIA}$ | 19760 | 9856 | 24313 |
| | $N_{SAARA}$ | 19449 | 11419 | 20314 |
| | $N_{SAMEA}$ | 12370 | 10692 | 28276 |
| | $N_{BOTDOM1}$ | 47 | 33 | 111 |
| Divergence/event times | $T_{IRTUR}$ | 4666 | 3909 | 5218 |
| | $T_{DOME1}$ | 2935 | 2543 | 3250 |
| | $T_{BOTDOM1}$ | 2543 | 2292 | 2858 |
| | $T_{SPAIN}$ | 2179 | 2068 | 2427 |
| | $T_{CANEA}$ | 1442 | 1040 | 1490 |
| | $T_{SAARA}$ | 1386 | 1108 | 1827 |
| | $T_{EASIA}$ | 1289 | 1065 | 1497 |
| | $T_{SAMEA}$ | 1285 | 1052 | 1417 |
| | $T_{EURAM}$ | 1201 | 1045 | 1567 |
| | $T^{b}_{MIG}$ | 1174 | 132 | 1245 |
| | $T^{a}_{MIG}$ | 1020 | 82 | 1020 |
| | $T^{c}_{MIG}$ | 118 | 50 | 415 |
| Migrations/admixture proportions | $\alpha^{c}_{MIG}$ | 0.488 | 0.435 | 0.493 |
| | $\alpha^{a}_{MIG}$ | 0.481 | 0.451 | 0.491 |
| | $\alpha^{b}_{MIG}$ | 0.401 | 0.215 | 0.441 |

**Supplementary Table 11 | Passport data for *Medicago sativa* accessions included in this study.**

| code | name | taxon | status | country | batch | ploidy | ploidy_sorce | passportID |
|---|---|---|---|---|---|---|---|---|
| ENV_2025_03_0001 | kaminuskura nagano | sativa | CULTIVATED | JPN | 2025 | 4x | assumed | |
| ENV_2025_03_0002 | nakajo nakano | sativa | CULTIVATED | JPN | 2025 | 4x | assumed | |
| ENV_2025_03_0003 | saku nagano | sativa | CULTIVATED | JPN | 2025 | 4x | assumed | |
| ENV_2025_03_0004 | yotsuga nagano | sativa | CULTIVATED | JPN | 2025 | 4x | assumed | |
| ENV_2025_03_0005 | saka nagano | sativa | CULTIVATED | JPN | 2025 | 4x | assumed | |
| ENV_2025_03_0006 | takegawa yamana | sativa | CULTIVATED | JPN | 2025 | 4x | assumed | |
| ENV_2025_03_0007 | nagakuk aichi | sativa | CULTIVATED | JPN | 2025 | 4x | assumed | |
| ENV_2025_03_0008 | Toyohaski Aiki | sativa | CULTIVATED | JPN | 2025 | 4x | assumed | |
| ENV_2025_03_0009 | Lahontan | sativa | CULTIVATED | USA | 2025 | 4x | assumed | |
| ENV_2025_03_0010 | Osjieka 4 | sativa | CULTIVATED | BIH | 2025 | 4x | assumed | |
| ENV_2025_03_0011 | Osjieka 66 | sativa | CULTIVATED | BIH | 2025 | 4x | assumed | |
| ENV_2025_03_0012 | MOAPA | sativa | CULTIVATED | ESP | 2025 | 4x | assumed | |
| ENV_2025_03_0013 | MIREILLE | sativa | CULTIVATED | FRA | 2025 | 4x | assumed | |
| ENV_2025_03_0014 | BACCKNA | sativa | CULTIVATED | SRB | 2025 | 4x | assumed | |
| ENV_2025_03_0015 | VRSAC | sativa | CULTIVATED | SRB | 2025 | 4x | assumed | |
| ENV_2025_03_0016 | Miechowska | varia | CULTIVATED | POL | 2025 | 4x | flow cytometry | |
| ENV_2025_03_0017 | Teton | sativa | CULTIVATED | USA | 2025 | 4x | assumed | |
| ENV_2025_03_0018 | Tuckora | sativa | CULTIVATED | GBR | 2025 | 4x | assumed | |
| ENV_2025_03_0019 | d'Harmigny | sativa | LANDRACE | FRA | 2025 | 4x | assumed | |
| ENV_2025_03_0020 | Emeraude | sativa | CULTIVATED | FRA | 2025 | 4x | assumed | |
| ENV_2025_03_0021 | ES107 | sativa | WILD | ESP | 2025 | 4x | assumed | |
| ENV_2025_03_0022 | ES004 | sativa | WILD | ESP | 2025 | 4x | assumed | |
| ENV_2025_03_0023 | ES009 | sativa | WILD | ESP | 2025 | 4x | assumed | |
| ENV_2025_03_0024 | ES012 | sativa | WILD | ESP | 2025 | 4x | assumed | |
| ENV_2025_03_0025 | ES031 | sativa | WILD | ESP | 2025 | 4x | assumed | |
| ENV_2025_03_0026 | ES032 | sativa | WILD | ESP | 2025 | 4x | assumed | |
| ENV_2025_03_0027 | ES034 | sativa | WILD | ESP | 2025 | 4x | assumed | |
| ENV_2025_03_0028 | ES036 | sativa | WILD | ESP | 2025 | 4x | assumed | |
| ENV_2025_03_0029 | ES037 | sativa | WILD | ESP | 2025 | 4x | assumed | |
| ENV_2025_03_0030 | ES038 | sativa | WILD | ESP | 2025 | 4x | assumed | |
| ENV_2025_03_0031 | ES039 | sativa | WILD | ESP | 2025 | 4x | assumed | |
| ENV_2025_03_0032 | ES062 | sativa | WILD | ESP | 2025 | 4x | assumed | |
| ENV_2025_03_0033 | Vishka | sativa | LANDRACE | AFG | 2025 | 4x | assumed | PI253949 |

| code | name | taxon | status | country | batch | ploidy | ploidy_sorce | passportID |
|---|---|---|---|---|---|---|---|---|
| ENV_2025_03_0034 | K 1743 | sativa | LANDRACE | AFG | 2025 | 4x | assumed | PI253950 |
| ENV_2025_03_0035 | K 1763 | sativa | LANDRACE | AFG | 2025 | 4x | assumed | PI253951 |
| ENV_2025_03_0036 | RAMBLER | sativa | LANDRACE | CAN | 2025 | 4x | assumed | PI255962 |
| ENV_2025_03_0037 | AZERBAIDZHANSKAIA 262 | sativa | LANDRACE | AZE | 2025 | 4x | assumed | PI258817 |
| ENV_2025_03_0038 | PLOWDIV | sativa | CULTIVATED | BGR | 2025 | 4x | assumed | PI259523 |
| ENV_2025_03_0039 | SOFIA | sativa | LANDRACE | BGR | 2025 | 4x | assumed | PI259524 |
| ENV_2025_03_0040 | MANDJURSKAJA | sativa | LANDRACE | BGR | 2025 | 4x | assumed | PI259525 |
| ENV_2025_03_0041 | TOTANA | sativa | LANDRACE | ESP | 2025 | 4x | assumed | PI286374 |
| ENV_2025_03_0042 | SCANTAMBURLO | sativa | WILD | ARG | 2025 | 4x | assumed | PI293373 |
| ENV_2025_03_0043 | LIGUEN | sativa | CULTIVATED | CHL | 2025 | 4x | assumed | PI302763 |
| ENV_2025_03_0044 | VALLE HUASCO Synthetic II | sativa | LANDRACE | CHL | 2025 | 4x | assumed | PI302764 |
| ENV_2025_03_0045 | TIERRA DE CAMPOS | sativa | CULTIVATED | ESP | 2025 | 4x | assumed | PI310339 |
| ENV_2025_03_0046 | No. 1158 | sativa | CULTIVATED | AFG | 2025 | 4x | assumed | PI317460 |
| ENV_2025_03_0047 | A-216 | sativa | LANDRACE | ESP | 2025 | 4x | assumed | PI319043 |
| ENV_2025_03_0048 | POLYHYBRIDA | sativa | CULTIVATED | ARG | 2025 | 4x | assumed | PI331179 |
| ENV_2025_03_0049 | VIR 5068 | sativa | WILD | AZE | 2025 | 4x | assumed | PI502465 |
| ENV_2025_03_0050 | VIR 4840 | sativa | WILD | AZE | 2025 | 4x | assumed | PI502467 |
| ENV_2025_03_0051 | VIR 30088 | varia | WILD | ARM | 2025 | 4x | flow cytometry | PI502493 |
| ENV_2025_03_0052 | VIR 38818 | varia | CULTIVATED | TJK | 2025 | 4x | flow cytometry | PI502496 |
| ENV_2025_03_0053 | ILCA 7321 | sativa | UNCERTAIN | PRT | 2025 | 4x | assumed | PI517243 |
| ENV_2025_03_0054 | KOHLI | sativa | WILD | YEM | 2025 | 4x | assumed | PI517245 |
| ENV_2025_03_0055 | BANDI | sativa | WILD | YEM | 2025 | 4x | assumed | PI517246 |
| ENV_2025_03_0056 | PRESCOT | sativa | LANDRACE | DNK | 2025 | 4x | assumed | PI517248 |
| ENV_2025_03_0057 | 86TK1293-001 | sativa | LANDRACE | PAK | 2025 | 4x | assumed | PI547052 |
| ENV_2025_03_0058 | 86TK1298-001 | sativa | LANDRACE | PAK | 2025 | 4x | assumed | PI547054 |
| ENV_2025_03_0059 | ASPIT | sativa | LANDRACE | PAK | 2025 | 4x | assumed | PI547059 |
| ENV_2025_03_0060 | Riksha | sativa | LANDRACE | PAK | 2025 | 4x | assumed | PI547060 |
| ENV_2025_03_0061 | 86PK1295-004 | sativa | LANDRACE | PAK | 2025 | 4x | assumed | PI577461 |
| ENV_2025_03_0062 | 565 | sativa | LANDRACE | TJK | 2025 | 4x | assumed | PI577574 |
| ENV_2025_03_0063 | 2027 | falcata | WILD | BGR | 2025 | 4x | flow cytometry | PI577584 |
| ENV_2025_03_0064 | 143 | varia | LANDRACE | SWE | 2025 | 4x | flow cytometry | PI631834 |
| ENV_2025_03_0065 | AAC Nikon | sativa | CULTIVATED | CAN | 2025 | 4x | assumed | |
| ENV_2025_03_0066 | Mezzo | sativa | CULTIVATED | FRA | 2025 | 4x | assumed | |
| ENV_2025_03_0067 | Exagone | sativa | CULTIVATED | FRA | 2025 | 4x | assumed | |
| ENV_2025_03_0068 | OS-200 | sativa | CULTIVATED | HRV | 2025 | 4x | assumed | |

| code | name | taxon | status | country | batch | ploidy | ploidy_sorce | passportID |
|---|---|---|---|---|---|---|---|---|
| ENV_2025_03_0069 | OS-101 | sativa | CULTIVATED | HRV | 2025 | 4x | assumed | |
| ENV_2025_03_0070 | Quadrille | sativa | CULTIVATED | FRA | 2025 | 4x | assumed | |
| ENV_2025_03_0071 | Banat VS | sativa | CULTIVATED | SRB | 2025 | 4x | assumed | |
| ENV_2025_03_0072 | NS Tara | sativa | CULTIVATED | SRB | 2025 | 4x | assumed | |
| ENV_2025_03_0073 | 1863 | falcata | LANDRACE | CAN | 2025 | 2x | flow cytometry | PI631570 |
| ENV_2025_03_0074 | 963 | falcata | LANDRACE | GRC | 2025 | 4x | flow cytometry | PI631594 |
| ENV_2025_03_0075 | 147 | falcata | LANDRACE | SWE | 2025 | 4x | flow cytometry | PI631836 |
| ENV_2025_03_0076 | 165 | falcata | LANDRACE | SWE | 2025 | 4x | flow cytometry | PI631850 |
| ENV_2025_03_0077 | 175 | falcata | LANDRACE | SWE | 2025 | 4x | flow cytometry | PI631857 |
| ENV_2025_03_0078 | VIR-30089 | caerulea | CULTIVATED | ARM | 2025 | 2x | assumed | PI631924 |
| ENV_2025_03_0079 | JR-5 | sativa | CULTIVATED | PAK | 2025 | 4x | assumed | PI631954 |
| ENV_2025_03_0080 | 2839 | sativa | LANDRACE | TKM | 2025 | 4x | assumed | PI631987 |
| ENV_2025_03_0082 | ICC 137187 | sativa | CULTIVATED | TJK | 2025 | 4x | assumed | W624994 |
| ENV_2025_03_0083 | IG 139457 | sativa | LANDRACE | TJK | 2025 | 4x | assumed | W626206 |
| ENV_2025_03_0084 | TJK2006:088 | sativa | WILD | TJK | 2025 | 4x | assumed | W627967 |
| ENV_2025_03_0085 | ARM09-82 | caerulea | WILD | ARM | 2025 | 2x | assumed | W637068 |
| ENV_2025_03_0086 | VIR 30081 | sativa | LANDRACE | ARM | 2025 | 4x | assumed | W639955 |
| ENV_2025_03_0087 | VIR 21271 | sativa | CULTIVATED | TJK | 2025 | 4x | assumed | W639963 |
| ENV_2025_03_0088 | VIR 21272 | sativa | WILD | TJK | 2025 | 4x | assumed | W639964 |
| ENV_2025_03_0089 | MS3 | sativa | CULTIVATED | TUR | 2025 | 4x | assumed | |
| ENV_2025_03_0090 | Hicazi | sativa | LANDRACE | TUR | 2025 | 4x | assumed | |
| ENV_2025_03_0091 | Sementi | sativa | CULTIVATED | TUR | 2025 | 4x | assumed | |
| ENV_2025_03_0097 | Europe | sativa | CULTIVATED | FRA | 2025 | 4x | assumed | |
| ENV_2025_03_0098 | Argadem | sativa | CULTIVATED | FRA | 2025 | 4x | assumed | |
| ENV_2025_03_0099 | 3429 | sativa | UNCERTAIN | RUS | 2025 | 4x | assumed | |
| ENV_2025_03_0100 | Gabès | sativa | CULTIVATED | TUN | 2025 | 4x | assumed | FR001-1408 |
| ENV_2025_03_0101 | Totana | sativa | LANDRACE | TUN | 2025 | 4x | assumed | |
| ENV_2025_03_0102 | Daye2 | sativa | CULTIVATED | CHN | 2025 | 4x | assumed | |
| ENV_2025_03_0103 | Gannong9 | sativa | CULTIVATED | CHN | 2025 | 4x | assumed | |
| ENV_2025_03_0104 | Zhongmu1 | sativa | CULTIVATED | CHN | 2025 | 4x | assumed | |
| ENV_2025_03_0105 | Moapa | sativa | UNCERTAIN | ESP | 2025 | 4x | assumed | |
| ENV_2025_03_0106 | krakov | sativa | UNCERTAIN | POL | 2025 | 4x | assumed | |
| ENV_2025_03_0107 | Oaxaca | sativa | CULTIVATED | MEX | 2025 | 4x | assumed | |
| ENV_2025_03_0108 | NA | NA | UNCERTAIN | IND | 2025 | 4x | assumed | |
| ENV_2025_03_0109 | Pacir | sativa | UNCERTAIN | SRB | 2025 | 4x | assumed | |

| code | name | taxon | status | country | batch | ploidy | ploidy_sorce | passportID |
|---|---|---|---|---|---|---|---|---|
| ENV_2025_03_0110 | Stela | sativa | CULTIVATED | HRV | 2025 | 4x | assumed | |
| ENV_2025_03_0111 | Vuka | sativa | CULTIVATED | HRV | 2025 | 4x | assumed | |
| ENV_2025_03_0112 | Slavonka | sativa | CULTIVATED | HRV | 2025 | 4x | assumed | |
| ENV_2025_03_0113 | Europe | sativa | CULTIVATED | FRA | 2025 | 4x | assumed | |
| ENV_2025_03_0114 | Europe | sativa | CULTIVATED | FRA | 2025 | 4x | assumed | |
| ENV_2025_03_0115 | Europe | sativa | CULTIVATED | FRA | 2025 | 4x | assumed | |
| ENV_2025_03_0116 | OS_99 | sativa | CULTIVATED | HRV | 2025 | 4x | assumed | |
| ENV_2025_03_0117 | Stela | sativa | CULTIVATED | HRV | 2025 | 4x | assumed | |
| ENV_2025_03_0118 | Vuka | sativa | CULTIVATED | HRV | 2025 | 4x | assumed | |
| ENV_2025_03_0119 | Slavonka | sativa | CULTIVATED | HRV | 2025 | 4x | assumed | |
| ENV_2025_03_0120 | Drava | sativa | CULTIVATED | HRV | 2025 | 4x | assumed | |
| ENV_2025_03_0121 | ES013 | sativa | WILD | ESP | 2025 | 4x | assumed | |
| ENV_2025_03_0122 | ES015 | sativa | WILD | ESP | 2025 | 4x | assumed | |
| ENV_2025_03_0123 | ES016 | sativa | WILD | ESP | 2025 | 4x | assumed | |
| ENV_2025_03_0124 | ES018 | sativa | WILD | ESP | 2025 | 4x | assumed | |
| ENV_2025_03_0125 | ES020 | sativa | WILD | ESP | 2025 | 4x | assumed | |
| ENV_2025_03_0126 | ES022 | sativa | WILD | ESP | 2025 | 4x | assumed | |
| ENV_2025_03_0127 | ES023 | sativa | WILD | ESP | 2025 | 4x | assumed | |
| ENV_2025_03_0128 | ES026 | sativa | WILD | ESP | 2025 | 4x | assumed | |
| ENV_2025_03_0129 | K 997 | sativa | LANDRACE | EGY | 2025 | 4x | assumed | PI250095 |
| ENV_2025_03_0130 | SARAB | sativa | LANDRACE | IRN | 2025 | 4x | assumed | PI250740 |
| ENV_2025_03_0131 | K 729 | sativa | LANDRACE | AFG | 2025 | 4x | assumed | PI250779 |
| ENV_2025_03_0132 | K 730 | sativa | LANDRACE | AFG | 2025 | 4x | assumed | PI250780 |
| ENV_2025_03_0133 | K 731 | sativa | LANDRACE | AFG | 2025 | 4x | assumed | PI250781 |
| ENV_2025_03_0134 | K 1545 | sativa | LANDRACE | IRN | 2025 | 4x | assumed | PI250935 |
| ENV_2025_03_0135 | K 1573 | sativa | LANDRACE | IRN | 2025 | 4x | assumed | PI250936 |
| ENV_2025_03_0136 | No. 2084 | sativa | LANDRACE | ESP | 2025 | 4x | assumed | PI253420 |
| ENV_2025_03_0137 | No. 8708 | sativa | LANDRACE | IND | 2025 | 4x | assumed | PI164415 |
| ENV_2025_03_0138 | YONCA | sativa | CULTIVATED | TUR | 2025 | 4x | assumed | PI167263 |
| ENV_2025_03_0139 | No. 7576 | sativa | WILD | TUR | 2025 | 4x | assumed | PI172982 |
| ENV_2025_03_0140 | No. 9892 | sativa | WILD | IND | 2025 | 4x | assumed | PI174881 |
| ENV_2025_03_0141 | No. 9202 | sativa | WILD | TUR | 2025 | 4x | assumed | PI177011 |
| ENV_2025_03_0142 | No. 10886 | sativa | WILD | IND | 2025 | 4x | assumed | PI179702 |
| ENV_2025_03_0143 | No. 10713 | sativa | WILD | IND | 2025 | 4x | assumed | PI179946 |
| ENV_2025_03_0144 | No. 11006 | sativa | WILD | IND | 2025 | 4x | assumed | PI179947 |

| code | name | taxon | status | country | batch | ploidy | ploidy_sorce | passportID |
|---|---|---|---|---|---|---|---|---|
| ENV_2025_03_0145 | Iranian alfalfa | sativa | UNCERTAIN | TUR | 2025 | 4x | assumed | PI464765 |
| ENV_2025_03_0146 | CN 40113 | sativa | UNCERTAIN | TUR | 2025 | 4x | assumed | PI464785 |
| ENV_2025_03_0147 | CN 40116 | sativa | UNCERTAIN | TUR | 2025 | 4x | assumed | PI464794 |
| ENV_2025_03_0148 | CN 39617 | varia | LANDRACE | CAN | 2025 | 4x | flow cytometry | PI468054 |
| ENV_2025_03_0149 | CN 39618 | sativa | LANDRACE | CAN | 2025 | 4x | assumed | PI468055 |
| ENV_2025_03_0150 | SOUTH AFRICAN STANDARD | sativa | CULTIVATED | ZAF | 2025 | 4x | assumed | PI473571 |
| ENV_2025_03_0151 | VAHSSKAJA 300 | sativa | CULTIVATED | TJK | 2025 | 4x | assumed | PI476392 |
| ENV_2025_03_0152 | Capinota | sativa | CULTIVATED | BOL | 2025 | 4x | assumed | PI478442 |
| ENV_2025_03_0153 | VELA | sativa | WILD | CAN | 2025 | 4x | assumed | PI435317 |
| ENV_2025_03_0154 | TREK | sativa | LANDRACE | CAN | 2025 | 4x | assumed | PI442810 |
| ENV_2025_03_0155 | AK 9 | sativa | CULTIVATED | CHL | 2025 | 4x | assumed | PI449312 |
| ENV_2025_03_0156 | AK 10 | sativa | CULTIVATED | CHL | 2025 | 4x | assumed | PI449313 |
| ENV_2025_03_0157 | AK 11A | sativa | CULTIVATED | CHL | 2025 | 4x | assumed | PI449314 |
| ENV_2025_03_0158 | RAYEN | sativa | CULTIVATED | CHL | 2025 | 4x | assumed | PI449323 |
| ENV_2025_03_0159 | SAN MIGUELITO | sativa | CULTIVATED | MEX | 2025 | 4x | assumed | PI449455 |
| ENV_2025_03_0160 | A. LUCERNE | sativa | LANDRACE | MEX | 2025 | 4x | assumed | PI451727 |
| ENV_2025_03_0161 | Celsius | sativa | CULTIVATED | ITA | 2025 | 4x | assumed | |
| ENV_2025_03_0162 | Galaxie | sativa | CULTIVATED | FRA | 2025 | 4x | assumed | |
| ENV_2025_03_0163 | Farandole | sativa | CULTIVATED | FRA | 2025 | 4x | assumed | |
| ENV_2025_03_0164 | NS Danica | sativa | CULTIVATED | SRB | 2025 | 4x | assumed | |
| ENV_2025_03_0165 | L0354 | sativa | CULTIVATED | FRA | 2025 | 4x | assumed | |
| ENV_2025_03_0166 | AC MÃƒÂ©lodie | sativa | CULTIVATED | CAN | 2025 | 4x | assumed | |
| ENV_2025_03_0167 | Dulciane | sativa | CULTIVATED | FRA | 2025 | 4x | assumed | |
| ENV_2025_03_0168 | L2467 | sativa | CULTIVATED | FRA | 2025 | 4x | assumed | |
| ENV_2025_03_0169 | No. 267 | sativa | LANDRACE | AFG | 2025 | 4x | assumed | PI317453 |
| ENV_2025_03_0170 | No. 402 | sativa | UNCERTAIN | AFG | 2025 | 4x | assumed | PI317455 |
| ENV_2025_03_0171 | ALAF | sativa | LANDRACE | AFG | 2025 | 4x | assumed | PI317458 |
| ENV_2025_03_0172 | No. 838 | sativa | WILD | AFG | 2025 | 4x | assumed | PI317459 |
| ENV_2025_03_0173 | 93 | varia | CULTIVATED | TUR | 2025 | 2x4x | flow cytometry | PI383693 |
| ENV_2025_03_0174 | D 686 | sativa | LANDRACE | IRN | 2025 | 4x | assumed | PI384885 |
| ENV_2025_03_0175 | JE 078 | sativa | CULTIVATED | TUR | 2025 | 4x | assumed | PI464775 |
| ENV_2025_03_0176 | JE 113 | varia | CULTIVATED | TUR | 2025 | 4x | flow cytometry | PI464803 |
| ENV_2025_03_0177 | PF 5847 | sativa | UNCERTAIN | CHL | 2025 | 4x | assumed | |
| ENV_2025_03_0178 | Triesdorfer | sativa | CULTIVATED | DEU | 2025 | 4x | assumed | |
| ENV_2025_03_0179 | Vertilenda 2 | sativa | CULTIVATED | HUN | 2025 | 4x | assumed | |

| code | name | taxon | status | country | batch | ploidy | ploidy_sorce | passportID |
|---|---|---|---|---|---|---|---|---|
| ENV_2025_03_0180 | Furaz | sativa | CULTIVATED | HUN | 2025 | 4x | assumed | |
| ENV_2025_03_0181 | Iroquois | sativa | CULTIVATED | CAN | 2025 | 4x | assumed | |
| ENV_2025_03_0182 | Tapiszelei | sativa | UNCERTAIN | HUN | 2025 | 4x | assumed | |
| ENV_2025_03_0183 | Team FC 40844 | sativa | CULTIVATED | CAN | 2025 | 4x | assumed | |
| ENV_2025_03_0184 | Hairy peruvian | sativa | LANDRACE | ISR | 2025 | 4x | assumed | |
| ENV_2025_03_0185 | LÃ¸Lu8205 | NA | CULTIVATED | NOR | 2025 | 4x | assumed | |
| ENV_2025_03_0186 | LÃ¸Lu8202 | NA | CULTIVATED | NOR | 2025 | 4x | assumed | |
| ENV_2025_03_0187 | LÃ¸Lu8204 | NA | CULTIVATED | NOR | 2025 | 4x | assumed | |
| ENV_2025_03_0188 | LÃ¸Lu8201 | NA | CULTIVATED | NOR | 2025 | 4x | assumed | |
| ENV_2025_03_0189 | LÃ¸Lu8401 | NA | CULTIVATED | NOR | 2025 | 4x | assumed | |
| ENV_2025_03_0190 | LÃ¸Lu8203 | NA | CULTIVATED | NOR | 2025 | 4x | assumed | |
| ENV_2025_03_0191 | LÃ¸Lu8713 | NA | CULTIVATED | NOR | 2025 | 4x | assumed | |
| ENV_2025_03_0192 | LÃ¸Lu8711 | NA | CULTIVATED | NOR | 2025 | 4x | assumed | |
| ENV_2025_03_0241 | R-92 | sativa | LANDRACE | BOL | 2025 | 4x | assumed | PI478443 |
| ENV_2025_03_0242 | Criolla | sativa | LANDRACE | BOL | 2025 | 4x | assumed | PI478447 |
| ENV_2025_03_0243 | R-142 | sativa | CULTIVATED | BOL | 2025 | 4x | assumed | PI478451 |
| ENV_2025_03_0244 | Pompeya | sativa | CULTIVATED | BOL | 2025 | 4x | assumed | PI478455 |
| ENV_2025_03_0245 | California Common | sativa | WILD | BOL | 2025 | 4x | assumed | PI478465 |
| ENV_2025_03_0246 | SAN PEDRO | sativa | WILD | PER | 2025 | 4x | assumed | PI478511 |
| ENV_2025_03_0247 | Yaragua | sativa | LANDRACE | PER | 2025 | 4x | assumed | PI478532 |
| ENV_2025_03_0248 | Omate | sativa | LANDRACE | PER | 2025 | 4x | assumed | PI478533 |
| ENV_2025_03_0249 | Mochona | sativa | CULTIVATED | PER | 2025 | 4x | assumed | PI478554 |
| ENV_2025_03_0250 | Pachas | sativa | CULTIVATED | PER | 2025 | 4x | assumed | PI478555 |
| ENV_2025_03_0251 | Coro | sativa | CULTIVATED | PER | 2025 | 4x | assumed | PI478556 |
| ENV_2025_03_0252 | Vitor | sativa | CULTIVATED | PER | 2025 | 4x | assumed | PI478559 |
| ENV_2025_03_0253 | Curibaya | sativa | UNCERTAIN | PER | 2025 | 4x | assumed | PI478563 |
| ENV_2025_03_0254 | Cuyruchaca | sativa | CULTIVATED | PER | 2025 | 4x | assumed | PI478570 |
| ENV_2025_03_0255 | Jequetepeque | sativa | CULTIVATED | PER | 2025 | 4x | assumed | PI478572 |
| ENV_2025_03_0256 | VIR 8950 | sativa | WILD | TKM | 2025 | 4x | assumed | PI502463 |
| ENV_2025_03_0257 | AC Viva | sativa | CULTIVATED | CAN | 2025 | 4x | assumed | |
| ENV_2025_03_0258 | Verdor | sativa | CULTIVATED | FRA | 2025 | 4x | assumed | |
| ENV_2025_03_0259 | Dentelle | sativa | CULTIVATED | FRA | 2025 | 4x | assumed | |
| ENV_2025_03_0260 | Barnor | sativa | CULTIVATED | FRA | 2025 | 4x | assumed | |
| ENV_2025_03_0261 | r2n_luz_2024_2 | sativa | CULTIVATED | FRA | 2025 | 4x | assumed | |
| ENV_2025_03_0262 | Exotic | sativa | CULTIVATED | FRA | 2025 | 4x | assumed | |

| code | name | taxon | status | country | batch | ploidy | ploidy_sorce | passportID |
|---|---|---|---|---|---|---|---|---|
| ENV_2025_03_0263 | L0340 | sativa | CULTIVATED | FRA | 2025 | 4x | assumed | |
| ENV_2025_03_0264 | Cigale | sativa | CULTIVATED | FRA | 2025 | 4x | assumed | |
| ENV_2025_03_0265 | LÃ¸Lu8915 | | CULTIVATED | NOR | 2025 | 4x | assumed | |
| ENV_2025_03_0266 | LÃ¸Lu8712 | | CULTIVATED | NOR | 2025 | 4x | assumed | |
| ENV_2025_03_0267 | LÃ¸Lu9317 | | CULTIVATED | NOR | 2025 | 4x | assumed | |
| ENV_2025_03_0268 | LÃ¸Lu9216 | | CULTIVATED | NOR | 2025 | 4x | assumed | |
| ENV_2025_03_0269 | LÃ¸Lu9820 | | CULTIVATED | NOR | 2025 | 4x | assumed | |
| ENV_2025_03_0270 | LÃ¸Lu9821 | | CULTIVATED | NOR | 2025 | 4x | assumed | |
| ENV_2025_03_0271 | LÃ¸Lu9822 | | CULTIVATED | NOR | 2025 | 4x | assumed | |
| ENV_2025_03_0272 | LÃ¸Lu9823 | | CULTIVATED | NOR | 2025 | 4x | assumed | |
| ENV_2025_03_0273 | Coba | sativa | UNCERTAIN | BGR | 2025 | 4x | assumed | |
| ENV_2025_03_0274 | Mezden silistrensko | sativa | UNCERTAIN | BGR | 2025 | 4x | assumed | |
| ENV_2025_03_0275 | Dunavka | sativa | CULTIVATED | BGR | 2025 | 4x | assumed | |
| ENV_2025_03_0276 | Pluto | sativa | CULTIVATED | DEU | 2025 | 4x | assumed | |
| ENV_2025_03_0277 | PF 5831 | sativa | CULTIVATED | CHL | 2025 | 4x | assumed | |
| ENV_2025_03_0278 | PF 5825 | sativa | CULTIVATED | CHL | 2025 | 4x | assumed | |
| ENV_2025_03_0279 | PF 5848 | sativa | CULTIVATED | CHL | 2025 | 4x | assumed | |
| ENV_2025_03_0280 | PF 5819 | sativa | CULTIVATED | CHL | 2025 | 4x | assumed | |
| ENV_2025_03_0281 | 3016 | sativa | UNCERTAIN | RUS | 2025 | 4x | assumed | |
| ENV_2025_03_0282 | 3023 | sativa | UNCERTAIN | RUS | 2025 | 4x | assumed | |
| ENV_2025_03_0283 | 3338 | sativa | UNCERTAIN | FRA | 2025 | 4x | assumed | |
| ENV_2025_03_0284 | Essex Baker | sativa | CULTIVATED | GBR | 2025 | 4x | assumed | |
| ENV_2025_03_0285 | Essax Gray | sativa | CULTIVATED | GBR | 2025 | 4x | assumed | |
| ENV_2025_03_0286 | Marlborough | sativa | CULTIVATED | GBR | 2025 | 4x | assumed | |
| ENV_2025_03_0287 | Ile de France | sativa | LANDRACE | FRA | 2025 | 4x | assumed | |
| ENV_2025_03_0288 | Socheville | sativa | LANDRACE | FRA | 2025 | 4x | assumed | |
| ENV_2025_03_0289 | Drylander | sativa | CULTIVATED | CAN | 2025 | 4x | assumed | |
| ENV_2025_03_0290 | XII-31 | sativa | UNCERTAIN | TUR | 2025 | 4x | assumed | |
| ENV_2025_03_0291 | XVI-28 | sativa | UNCERTAIN | TUR | 2025 | 4x | assumed | |
| ENV_2025_03_0292 | XIX-4 | sativa | UNCERTAIN | TUR | 2025 | 4x | assumed | |
| ENV_2025_03_0293 | XIX-19 | sativa | UNCERTAIN | TUR | 2025 | 4x | assumed | |
| ENV_2025_03_0294 | XXI-12 | sativa | UNCERTAIN | TUR | 2025 | 4x | assumed | |
| ENV_2025_03_0295 | XXVI-27 | sativa | UNCERTAIN | TUR | 2025 | 4x | assumed | |
| ENV_2025_03_0296 | Alexandra | sativa | CULTIVATED | HUN | 2025 | 4x | assumed | |
| ENV_2025_03_0297 | Hunor-40 | sativa | CULTIVATED | HUN | 2025 | 4x | assumed | |

| code | name | taxon | status | country | batch | ploidy | ploidy_sorce | passportID |
|---|---|---|---|---|---|---|---|---|
| ENV_2025_03_0298 | Nagyszenasi | sativa | CULTIVATED | HUN | 2025 | 4x | assumed | |
| ENV_2025_03_0299 | Kisvardai-1 | sativa | CULTIVATED | HUN | 2025 | 4x | assumed | |
| ENV_2025_03_0300 | Szarvasi-1 | sativa | CULTIVATED | HUN | 2025 | 4x | assumed | |
| ENV_2025_03_0301 | Lesy | sativa | CULTIVATED | HUN | 2025 | 4x | assumed | |
| ENV_2025_03_0302 | Barrier | sativa | CULTIVATED | CAN | 2025 | 4x | assumed | |
| ENV_2025_03_0303 | Sabre | sativa | CULTIVATED | CAN | 2025 | 4x | assumed | |
| ENV_2025_03_0304 | Europe | sativa | CULTIVATED | FRA | 2025 | 4x | assumed | |
| ENV_2025_03_0305 | ES096 | sativa | WILD | ESP | 2025 | 4x | assumed | |
| ENV_2025_03_0306 | ES100 | sativa | WILD | ESP | 2025 | 4x | assumed | |
| ENV_2025_03_0307 | ES108 | sativa | WILD | ESP | 2025 | 4x | assumed | |
| ENV_2025_03_0308 | ES110 | sativa | WILD | ESP | 2025 | 4x | assumed | |
| ENV_2025_03_0309 | ES113 | sativa | WILD | ESP | 2025 | 4x | assumed | |
| ENV_2025_03_0310 | ES116 | sativa | WILD | ESP | 2025 | 4x | assumed | |
| ENV_2025_03_0311 | ES119 | sativa | WILD | ESP | 2025 | 4x | assumed | |
| ENV_2025_03_0312 | ES122 | sativa | WILD | ESP | 2025 | 4x | assumed | |
| ENV_2025_03_0313 | ES140 | sativa | WILD | ESP | 2025 | 4x | assumed | |
| ENV_2025_03_0314 | ES142 | sativa | WILD | ESP | 2025 | 4x | assumed | |
| ENV_2025_03_0315 | ES144 | sativa | WILD | ESP | 2025 | 4x | assumed | |
| ENV_2025_03_0316 | ES146 | sativa | WILD | ESP | 2025 | 4x | assumed | |
| ENV_2025_03_0317 | ES147 | sativa | WILD | ESP | 2025 | 4x | assumed | |
| ENV_2025_03_0318 | ES149 | sativa | WILD | ESP | 2025 | 4x | assumed | |
| ENV_2025_03_0319 | Desibelle | sativa | CULTIVATED | FRA | 2025 | 4x | assumed | |
| ENV_2025_03_0320 | Calypso | sativa | CULTIVATED | CAN | 2025 | 4x | assumed | |
| ENV_2025_03_0321 | Yonjeh | sativa | CULTIVATED | IRN | 2025 | 4x | assumed | PI223386 |
| ENV_2025_03_0322 | No. 1634 | sativa | LANDRACE | IRN | 2025 | 4x | assumed | PI223388 |
| ENV_2025_03_0323 | RISHQEH | sativa | LANDRACE | AFG | 2025 | 4x | assumed | PI223787 |
| ENV_2025_03_0324 | LA AURORA | sativa | UNCERTAIN | GTM | 2025 | 4x | assumed | PI226684 |
| ENV_2025_03_0325 | Yunje | sativa | LANDRACE | IRN | 2025 | 4x | assumed | PI227370 |
| ENV_2025_03_0326 | SALADINA | sativa | LANDRACE | ARG | 2025 | 4x | assumed | PI234438 |
| ENV_2025_03_0327 | No. 15977 | sativa | LANDRACE | ESP | 2025 | 4x | assumed | PI234481 |
| ENV_2025_03_0328 | No.15982 | sativa | CULTIVATED | ESP | 2025 | 4x | assumed | PI234640 |
| ENV_2025_03_0329 | 3022 | sativa | UNCERTAIN | RUS | 2025 | 4x | assumed | |
| ENV_2025_03_0330 | 3446 | sativa | UNCERTAIN | RUS | 2025 | 4x | assumed | |
| ENV_2025_03_0331 | 3665 | sativa | UNCERTAIN | FRA | 2025 | 4x | assumed | |
| ENV_2025_03_0332 | Chartrainvilliers | sativa | LANDRACE | FRA | 2025 | 4x | assumed | |

| code | name | taxon | status | country | batch | ploidy | ploidy_sorce | passportID |
|---|---|---|---|---|---|---|---|---|
| ENV_2025_03_0333 | Frankenwarte | sativa | CULTIVATED | DEU | 2025 | 4x | assumed | |
| ENV_2025_03_0334 | ORUNJA | sativa | CULTIVATED | IRN | 2025 | 4x | assumed | PI141462 |
| ENV_2025_03_0335 | No. 145 | sativa | LANDRACE | ARG | 2025 | 4x | assumed | PI162457 |
| ENV_2025_03_0336 | No. 8361 | sativa | LANDRACE | IND | 2025 | 4x | assumed | PI163107 |
| ENV_2025_03_0337 | I-168-78 | sativa | LANDRACE | EGY | 2025 | 4x | assumed | PI527341 |
| ENV_2025_03_0338 | IFMP 558 | sativa | LANDRACE | EGY | 2025 | 4x | assumed | PI527348 |
| ENV_2025_03_0339 | REIMANA | sativa | LANDRACE | YEM | 2025 | 4x | assumed | PI538334 |
| ENV_2025_03_0340 | KAULI | sativa | LANDRACE | YEM | 2025 | 4x | assumed | PI538335 |
| ENV_2025_03_0341 | BAHDI (BARDI) | sativa | LANDRACE | YEM | 2025 | 4x | assumed | PI538336 |
| ENV_2025_03_0342 | 86TK1270-002 | sativa | LANDRACE | PAK | 2025 | 4x | assumed | PI547044 |
| ENV_2025_03_0343 | 86TK1276-004 | sativa | LANDRACE | PAK | 2025 | 4x | assumed | PI547046 |
| ENV_2025_03_0344 | 86TK1282-002 | sativa | WILD | PAK | 2025 | 4x | assumed | PI547049 |
| ENV_2025_03_0345 | OAXAQUENA | sativa | CULTIVATED | MEX | 2025 | 4x | assumed | PI422249 |
| ENV_2025_03_0346 | ECOTIPO HENDERSON | sativa | CULTIVATED | ARG | 2025 | 4x | assumed | PI434598 |
| ENV_2025_03_0347 | ECOTIPO ARDOHAIN | sativa | LANDRACE | ARG | 2025 | 4x | assumed | PI434602 |
| ENV_2025_03_0348 | ECOTIPO JOSE SANCHEZ | sativa | CULTIVATED | ARG | 2025 | 4x | assumed | PI434605 |
| ENV_2025_03_0349 | SAN MARTIN FAV | sativa | CULTIVATED | ARG | 2025 | 4x | assumed | PI434607 |
| ENV_2025_03_0350 | ECOTIPO MAROS JUAREZ | sativa | LANDRACE | ARG | 2025 | 4x | assumed | PI434610 |
| ENV_2025_03_0351 | I-232-78 | sativa | WILD | EGY | 2025 | 4x | assumed | PI435224 |
| ENV_2025_03_0352 | I-253-78 | sativa | LANDRACE | EGY | 2025 | 4x | assumed | PI435235 |
| ENV_2025_03_0353 | 2284b | caerulea | LANDRACE | CAN | 2025 | 2x | assumed | PI577553 |
| ENV_2025_03_0354 | 2285 | caerulea | WILD | CAN | 2025 | 2x | assumed | PI577554 |
| ENV_2025_03_0355 | 1833 | falcata | WILD | BGR | 2025 | 2x | flow cytometry | PI577583 |
| ENV_2025_03_0356 | 78 | falcata | WILD | BGR | 2025 | 2x | flow cytometry | PI577585 |
| ENV_2025_03_0357 | 79 | falcata | WILD | BGR | 2025 | 2x | flow cytometry | PI577586 |
| ENV_2025_03_0358 | 80 | falcata | LANDRACE | BGR | 2025 | 2x | flow cytometry | PI577587 |
| ENV_2025_03_0359 | 81 | falcata | WILD | BGR | 2025 | 2x | flow cytometry | PI577588 |
| ENV_2025_03_0360 | 1860 | falcata | LANDRACE | CAN | 2025 | 2x | flow cytometry | PI631569 |
| ENV_2025_03_0361 | LÃ¸Lu9824 | | CULTIVATED | NOR | 2025 | 4x | assumed | |
| ENV_2025_03_0362 | LÃ¸Lu0326 | | CULTIVATED | NOR | 2025 | 4x | assumed | |
| ENV_2025_03_0363 | LÃ¸Lu0327 | | CULTIVATED | NOR | 2025 | 4x | assumed | |
| ENV_2025_03_0364 | LÃ¸Lu0328 | | CULTIVATED | NOR | 2025 | 4x | assumed | |
| ENV_2025_03_0365 | LÃ¸Lu0329 | | CULTIVATED | NOR | 2025 | 4x | assumed | |
| ENV_2025_03_0366 | LÃ¸Lu0330 | | CULTIVATED | NOR | 2025 | 4x | assumed | |
| ENV_2025_03_0367 | LÃ¸Lu0932 | | CULTIVATED | NOR | 2025 | 4x | assumed | |

| code | name | taxon | status | country | batch | ploidy | ploidy_sorce | passportID |
|---|---|---|---|---|---|---|---|---|
| ENV_2025_03_0368 | LÃ¸Lu0933 | | CULTIVATED | NOR | 2025 | 4x | assumed | |
| ENV_2025_03_0377 | VIR 38917 | sativa | CULTIVATED | TJK | 2025 | 4x | assumed | W639965 |
| ENV_2025_03_0378 | VIR 5159 | sativa | CULTIVATED | AZE | 2025 | 4x | assumed | W640011 |
| ENV_2025_03_0379 | 30085 | varia | WILD | ARM | 2025 | 4x | assumed | W646694 |
| ENV_2025_03_0380 | 154 | falcata | LANDRACE | SWE | 2025 | 4x | assumed | W65789 |
| ENV_2025_03_0381 | 164 | falcata | LANDRACE | SWE | 2025 | 4x | flow cytometry | W65799 |
| ENV_2025_03_0382 | 166 | falcata | LANDRACE | SWE | 2025 | 4x | flow cytometry | W65801 |
| ENV_2025_03_0383 | 2876 | falcata | LANDRACE | IRN | 2025 | 4x | flow cytometry | W65890 |
| ENV_2025_03_0384 | 964 | falcata | LANDRACE | GRC | 2025 | 4x | flow cytometry | W65893 |
| ENV_2025_03_0385 | Angus | sativa | CULTIVATED | CAN | 2025 | 4x | assumed | |
| ENV_2025_03_0386 | Anchor | sativa | CULTIVATED | CAN | 2025 | 4x | assumed | |
| ENV_2025_03_0387 | Karre | sativa | UNCERTAIN | CAN | 2025 | 4x | assumed | |
| ENV_2025_03_0388 | Valor | sativa | CULTIVATED | CAN | 2025 | 4x | assumed | |
| ENV_2025_03_0389 | Ovari tarkaviaragu | sativa | UNCERTAIN | HUN | 2025 | 4x | assumed | |
| ENV_2025_03_0390 | MV synalfa | sativa | CULTIVATED | HUN | 2025 | 4x | assumed | |
| ENV_2025_03_0391 | Ovari kuszo | sativa | UNCERTAIN | HUN | 2025 | 4x | assumed | |
| ENV_2025_03_0392 | Vertibanda | sativa | CULTIVATED | HUN | 2025 | 4x | assumed | |
| ENV_2025_03_0393 | Mamuntanas | sativa | CULTIVATED | ITA | 2025 | 4x | assumed | |
| ENV_2025_03_0394 | Baker | sativa | CULTIVATED | CAN | 2025 | 4x | assumed | |
| ENV_2025_03_0395 | Prospera | sativa | CULTIVATED | ITA | 2025 | 4x | assumed | |
| ENV_2025_03_0396 | Ultra | sativa | CULTIVATED | CAN | 2025 | 4x | assumed | |
| ENV_2025_03_0397 | Europe | sativa | CULTIVATED | FRA | 2025 | 4x | assumed | |
| ENV_2025_03_0398 | | | CULTIVATED | FRA | 2025 | 4x | flow cytometry | |
| ENV_2025_03_0399 | Europe | sativa | CULTIVATED | FRA | 2025 | 4x | assumed | |
| ENV_2025_03_0400 | AC Caribou | sativa | CULTIVATED | CAN | 2025 | 4x | assumed | |
| ENV_2025_03_0401 | ES063 | sativa | WILD | ESP | 2025 | 4x | assumed | |
| ENV_2025_03_0402 | ES064 | sativa | WILD | ESP | 2025 | 4x | assumed | |
| ENV_2025_03_0403 | ES066 | sativa | WILD | ESP | 2025 | 4x | assumed | |
| ENV_2025_03_0404 | ES067 | sativa | WILD | ESP | 2025 | 4x | assumed | |
| ENV_2025_03_0405 | ES069 | sativa | WILD | ESP | 2025 | 4x | assumed | |
| ENV_2025_03_0406 | ES072 | sativa | WILD | ESP | 2025 | 4x | assumed | |
| ENV_2025_03_0407 | ES073 | sativa | WILD | ESP | 2025 | 4x | assumed | |
| ENV_2025_03_0408 | ES075 | sativa | WILD | ESP | 2025 | 4x | assumed | |
| ENV_2025_03_0409 | L0337 | sativa | CULTIVATED | FRA | 2025 | 4x | assumed | |
| ENV_2025_03_0410 | RGT Cybelle | sativa | CULTIVATED | FRA | 2025 | 4x | assumed | |

| code | name | taxon | status | country | batch | ploidy | ploidy_sorce | passportID |
|---|---|---|---|---|---|---|---|---|
| ENV_2025_03_0411 | L2948 | sativa | CULTIVATED | FRA | 2025 | 4x | assumed | |
| ENV_2025_03_0412 | AC Brador | sativa | CULTIVATED | CAN | 2025 | 4x | assumed | |
| ENV_2025_03_0413 | Barmelie | sativa | CULTIVATED | FRA | 2025 | 4x | assumed | |
| ENV_2025_03_0414 | FÃ©licia | sativa | CULTIVATED | FRA | 2025 | 4x | assumed | |
| ENV_2025_03_0415 | L2743 | sativa | CULTIVATED | FRA | 2025 | 4x | assumed | |
| ENV_2025_03_0416 | OS-66 | sativa | CULTIVATED | HRV | 2025 | 4x | assumed | |
| ENV_2025_03_0417 | FORTIN PERGAMINO | sativa | CULTIVATED | ARG | 2025 | 4x | assumed | PI338718 |
| ENV_2025_03_0418 | IMPERIAL | sativa | LANDRACE | MEX | 2025 | 4x | assumed | PI343051 |
| ENV_2025_03_0419 | TANVERDE | sativa | LANDRACE | MEX | 2025 | 4x | assumed | PI343053 |
| ENV_2025_03_0420 | VELLUDA PERUANA | sativa | CULTIVATED | MEX | 2025 | 4x | assumed | PI343054 |
| ENV_2025_03_0421 | K-29241 | sativa | CULTIVATED | ARM | 2025 | 4x | assumed | PI345642 |
| ENV_2025_03_0422 | K-27731 | sativa | CULTIVATED | AZE | 2025 | 4x | assumed | PI345645 |
| ENV_2025_03_0423 | VASHSSKAYA 233 | sativa | LANDRACE | TJK | 2025 | 4x | assumed | PI345659 |
| ENV_2025_03_0424 | ISIS DAEHNFELDT | sativa | LANDRACE | DNK | 2025 | 4x | assumed | PI353440 |
| ENV_2025_03_0425 | G 13601 | sativa | LANDRACE | GRC | 2025 | 4x | assumed | PI206576 |
| ENV_2025_03_0426 | ESCOTA | sativa | LANDRACE | PER | 2025 | 4x | assumed | PI210161 |
| ENV_2025_03_0427 | No. 13024 | sativa | WILD | AFG | 2025 | 4x | assumed | PI211606 |
| ENV_2025_03_0428 | No. 12893 | sativa | CULTIVATED | AFG | 2025 | 4x | assumed | PI211607 |
| ENV_2025_03_0429 | No. 12976 | sativa | CULTIVATED | AFG | 2025 | 4x | assumed | PI211608 |
| ENV_2025_03_0430 | No. 12991 | sativa | WILD | AFG | 2025 | 4x | assumed | PI211609 |
| ENV_2025_03_0431 | No. 12998 | sativa | WILD | AFG | 2025 | 4x | assumed | PI211610 |
| ENV_2025_03_0432 | No. 13072 | sativa | LANDRACE | AFG | 2025 | 4x | assumed | PI212106 |
| ENV_2025_03_0433 | VIR 8123 | sativa | UNCERTAIN | MEX | 2025 | 4x | assumed | PI403950 |
| ENV_2025_03_0434 | VIR 12193 | sativa | LANDRACE | MEX | 2025 | 4x | assumed | PI403952 |
| ENV_2025_03_0435 | K-22048 | sativa | UNCERTAIN | AZE | 2025 | 4x | assumed | PI404209 |
| ENV_2025_03_0436 | MARLBOROUGH | sativa | WILD | NZL | 2025 | 4x | assumed | PI419486 |
| ENV_2025_03_0437 | No. 1 | sativa | LANDRACE | ESP | 2025 | 4x | assumed | PI420394 |
| ENV_2025_03_0438 | INIA-76 | sativa | UNCERTAIN | MEX | 2025 | 4x | assumed | PI420813 |
| ENV_2025_03_0439 | ATLIXSCO | sativa | LANDRACE | MEX | 2025 | 4x | assumed | PI422246 |
| ENV_2025_03_0440 | TANHUATO | sativa | LANDRACE | MEX | 2025 | 4x | assumed | PI422248 |
| ENV_2025_03_0441 | Caravali | sativa | CULTIVATED | PER | 2025 | 4x | assumed | PI478534 |
| ENV_2025_03_0442 | Tambo | sativa | CULTIVATED | PER | 2025 | 4x | assumed | PI478536 |
| ENV_2025_03_0443 | Macate | sativa | CULTIVATED | PER | 2025 | 4x | assumed | PI478538 |
| ENV_2025_03_0444 | Huaylas | sativa | LANDRACE | PER | 2025 | 4x | assumed | PI478541 |
| ENV_2025_03_0445 | Llaclla | sativa | LANDRACE | PER | 2025 | 4x | assumed | PI478542 |

| code | name | taxon | status | country | batch | ploidy | ploidy_sorce | passportID |
|---|---|---|---|---|---|---|---|---|
| ENV_2025_03_0446 | Tarahuay | sativa | LANDRACE | PER | 2025 | 4x | assumed | PI478543 |
| ENV_2025_03_0447 | Sarria | sativa | CULTIVATED | PER | 2025 | 4x | assumed | PI478547 |
| ENV_2025_03_0448 | Cullaspurro | sativa | CULTIVATED | PER | 2025 | 4x | assumed | PI478551 |
| ENV_2025_03_0449 | LÃ¸Lu8714 | | CULTIVATED | NOR | 2025 | 4x | assumed | |
| ENV_2025_03_0450 | MLL90-3 | | CULTIVATED | NOR | 2025 | 4x | assumed | |
| ENV_2025_03_0451 | MLL90-4 | | CULTIVATED | NOR | 2025 | 4x | assumed | |
| ENV_2025_03_0452 | MLL90-5 | | CULTIVATED | NOR | 2025 | 4x | assumed | |
| ENV_2025_03_0453 | MLL90-6 | | CULTIVATED | NOR | 2025 | 4x | assumed | |
| ENV_2025_03_0454 | MLL90-7 | | CULTIVATED | NOR | 2025 | 4x | assumed | |
| ENV_2025_03_0455 | MLL90-8 | | CULTIVATED | NOR | 2025 | 4x | assumed | |
| ENV_2025_03_0456 | LÃ¸Lu9318/MLL90-2 | | CULTIVATED | NOR | 2025 | 4x | assumed | |
| ENV_2025_03_0457 | PAK 24 | sativa | LANDRACE | PAK | 2025 | 4x | assumed | PI632058 |
| ENV_2025_03_0458 | W6 14139 | sativa | CULTIVATED | PAK | 2025 | 4x | assumed | PI632066 |
| ENV_2025_03_0459 | W6 14147 | sativa | WILD | PAK | 2025 | 4x | assumed | PI632072 |
| ENV_2025_03_0460 | JR-32 | sativa | WILD | PAK | 2025 | 4x | assumed | PI632081 |
| ENV_2025_03_0461 | 145 | sativa | LANDRACE | SWE | 2025 | 4x | assumed | PI634028 |
| ENV_2025_03_0462 | APARANSKAJA-40 | sativa | CULTIVATED | ARM | 2025 | 4x | assumed | PI641379 |
| ENV_2025_03_0463 | ICC 136986 | sativa | WILD | TJK | 2025 | 4x | assumed | PI673038 |
| ENV_2025_03_0464 | ICC 136999 | sativa | WILD | TJK | 2025 | 4x | assumed | PI673039 |
| ENV_2025_03_0465 | Bunbluehend | sativa | CULTIVATED | DEU | 2025 | 4x | assumed | |
| ENV_2025_03_0466 | Alaska falcata | sativa | CULTIVATED | USA | 2025 | 4x | assumed | |
| ENV_2025_03_0467 | No. 2 | sativa | WILD | IRQ | 2025 | 4x | assumed | PI212368 |
| ENV_2025_03_0468 | RISHQEH | sativa | CULTIVATED | AFG | 2025 | 4x | assumed | PI223789 |
| ENV_2025_03_0469 | No. 371 | sativa | UNCERTAIN | AFG | 2025 | 4x | assumed | PI317454 |
| ENV_2025_03_0470 | No. 506 | sativa | LANDRACE | AFG | 2025 | 4x | assumed | PI317457 |
| ENV_2025_03_0471 | MSBP1 | sativa | CULTIVATED | TUR | 2025 | 4x | assumed | |
| ENV_2025_03_0472 | Bilensoy | sativa | CULTIVATED | TUR | 2025 | 4x | assumed | |
| ENV_2025_03_0473 | ICC 137095 | sativa | LANDRACE | TJK | 2025 | 4x | assumed | PI673041 |
| ENV_2025_03_0474 | ICC 137105 | sativa | LANDRACE | TJK | 2025 | 4x | assumed | PI673042 |
| ENV_2025_03_0475 | ICC 137109 | sativa | LANDRACE | TJK | 2025 | 4x | assumed | PI673043 |
| ENV_2025_03_0476 | ARM 057 | sativa | CULTIVATED | ARM | 2025 | 4x | assumed | W623836 |
| ENV_2025_03_0477 | ICC 136887 | sativa | CULTIVATED | TJK | 2025 | 4x | assumed | W624947 |
| ENV_2025_03_0478 | ICC 136909 | sativa | CULTIVATED | TJK | 2025 | 4x | assumed | W624950 |
| ENV_2025_03_0479 | ICC 137176 | sativa | CULTIVATED | TJK | 2025 | 4x | assumed | W624989 |
| ENV_2025_03_0480 | ICC 137183 | sativa | CULTIVATED | TJK | 2025 | 4x | assumed | W624993 |

| code | name | taxon | status | country | batch | ploidy | ploidy_sorce | passportID |
|---|---|---|---|---|---|---|---|---|
| ENV_2025_03_0481 | Pavlowskaya | falcata | CULTIVATED | RUS | 2025 | 4x | flow cytometry | |
| ENV_2025_03_0482 | Gotenba Shizun | sativa | CULTIVATED | JPN | 2025 | 4x | assumed | |
| ENV_2025_03_0483 | daudosan Aichi | sativa | CULTIVATED | JPN | 2025 | 4x | assumed | |
| ENV_2025_03_0484 | Nagaski | sativa | CULTIVATED | JPN | 2025 | 4x | assumed | |
| ENV_2025_03_0485 | Maryama chiba | sativa | CULTIVATED | JPN | 2025 | 4x | assumed | |
| ENV_2025_03_0486 | Mozawa chiba | sativa | CULTIVATED | JPN | 2025 | 4x | assumed | |
| ENV_2025_03_0487 | Kamokawa chiba | sativa | CULTIVATED | JPN | 2025 | 4x | assumed | |
| ENV_2025_03_0488 | shinano nagano | sativa | CULTIVATED | JPN | 2025 | 4x | assumed | |
| ENV_2025_03_0489 | Bojnica | sativa | UNCERTAIN | BGR | 2025 | 4x | assumed | |
| ENV_2025_03_0490 | 684 | sativa | WILD | TJK | 2025 | 4x | assumed | |
| ENV_2025_03_0491 | 640 | sativa | UNCERTAIN | SWE | 2025 | 4x | assumed | |
| ENV_2025_03_0492 | PF 5815 | sativa | UNCERTAIN | CHL | 2025 | 4x | assumed | |
| ENV_2025_03_0493 | PF 5844 | sativa | UNCERTAIN | CHL | 2025 | 4x | assumed | |
| ENV_2025_03_0494 | PF 5804 | sativa | UNCERTAIN | CHL | 2025 | 4x | assumed | |
| ENV_2025_03_0495 | Algonquin | sativa | CULTIVATED | CAN | 2025 | 4x | assumed | |
| ENV_2025_03_0496 | Warrior | sativa | CULTIVATED | CAN | 2025 | 4x | assumed | |
| ENV_2025_03_0497 | ES125 | sativa | WILD | ESP | 2025 | 4x | assumed | |
| ENV_2025_03_0498 | ES126 | sativa | WILD | ESP | 2025 | 4x | assumed | |
| ENV_2025_03_0499 | ES127 | sativa | WILD | ESP | 2025 | 4x | assumed | |
| ENV_2025_03_0500 | ES129 | sativa | WILD | ESP | 2025 | 4x | assumed | |
| ENV_2025_03_0501 | ES132 | sativa | WILD | ESP | 2025 | 4x | assumed | |
| ENV_2025_03_0502 | ES135 | sativa | WILD | ESP | 2025 | 4x | assumed | |
| ENV_2025_03_0503 | ES137 | sativa | WILD | ESP | 2025 | 4x | assumed | |
| ENV_2025_03_0504 | ES138 | sativa | WILD | ESP | 2025 | 4x | assumed | |
| ENV_2025_03_0505 | Zhonglan2 | sativa | CULTIVATED | CHN | 2025 | 4x | assumed | |
| ENV_2025_03_0506 | Gannong3 | sativa | CULTIVATED | CHN | 2025 | 4x | assumed | |
| ENV_2025_03_0507 | Longmu803 | sativa | CULTIVATED | CHN | 2025 | 4x | assumed | |
| ENV_2025_03_0508 | Gold queen | sativa | CULTIVATED | CHN | 2025 | 4x | assumed | |
| ENV_2025_03_0509 | Xinjiang big leaf | sativa | CULTIVATED | CHN | 2025 | 4x | assumed | |
| ENV_2025_03_0510 | Xinjiang drought resistance | sativa | CULTIVATED | CHN | 2025 | 4x | assumed | |
| ENV_2025_03_0511 | Merchten | sativa | CULTIVATED | BEL | 2025 | 4x | assumed | |
| ENV_2025_03_0512 | Europe | sativa | CULTIVATED | FRA | 2025 | 4x | assumed | |
| ENV_2025_03_0513 | No. 1 | sativa | LANDRACE | IRQ | 2025 | 4x | assumed | PI212367 |
| ENV_2025_03_0514 | No. 13396 | sativa | LANDRACE | IND | 2025 | 4x | assumed | PI213005 |
| ENV_2025_03_0515 | No. 8701 | varia | UNCERTAIN | DNK | 2025 | 4x | flow cytometry | PI214218 |

| code | name | taxon | status | country | batch | ploidy | ploidy_sorce | passportID |
|---|---|---|---|---|---|---|---|---|
| ENV_2025_03_0516 | No. 13640 | sativa | UNCERTAIN | IND | 2025 | 4x | assumed | PI215595 |
| ENV_2025_03_0517 | LUCERNE DAEHNFELDT | sativa | LANDRACE | DNK | 2025 | 4x | assumed | PI217419 |
| ENV_2025_03_0518 | RISHQEH | sativa | WILD | AFG | 2025 | 4x | assumed | PI219927 |
| ENV_2025_03_0519 | No. 275 | sativa | WILD | AFG | 2025 | 4x | assumed | PI220301 |
| ENV_2025_03_0520 | No. 607 | sativa | WILD | AFG | 2025 | 4x | assumed | PI220598 |
| ENV_2025_03_0521 | No. 10803 | sativa | LANDRACE | IND | 2025 | 4x | assumed | PI180302 |
| ENV_2025_03_0522 | No. 10955 | sativa | LANDRACE | IND | 2025 | 4x | assumed | PI180303 |
| ENV_2025_03_0523 | No. 11096 | sativa | LANDRACE | IND | 2025 | 4x | assumed | PI183060 |
| ENV_2025_03_0524 | No. 11165 | sativa | LANDRACE | IND | 2025 | 4x | assumed | PI183328 |
| ENV_2025_03_0525 | No. 11394 | sativa | LANDRACE | IND | 2025 | 4x | assumed | PI183329 |
| ENV_2025_03_0526 | No. 11261 | sativa | LANDRACE | IND | 2025 | 4x | assumed | PI183404 |
| ENV_2025_03_0527 | RUSTIQUE | sativa | CULTIVATED | PRT | 2025 | 4x | assumed | PI199271 |
| ENV_2025_03_0528 | PROVENCE | sativa | CULTIVATED | PRT | 2025 | 4x | assumed | PI199272 |
| ENV_2025_03_0553 | OS-100 | sativa | CULTIVATED | HRV | 2025 | 4x | assumed | |
| ENV_2025_03_0554 | Carma | sativa | CULTIVATED | FRA | 2025 | 4x | assumed | |
| ENV_2025_03_0555 | Barallix | sativa | CULTIVATED | FRA | 2025 | 4x | assumed | |
| ENV_2025_03_0556 | Limory | varia | CULTIVATED | FRA | 2025 | 4x | assumed | |
| ENV_2025_03_0557 | Ozalee | sativa | CULTIVATED | FRA | 2025 | 4x | assumed | |
| ENV_2025_03_0558 | Andantino | sativa | CULTIVATED | FRA | 2025 | 4x | assumed | |
| ENV_2025_03_0559 | Barvince | sativa | CULTIVATED | FRA | 2025 | 4x | assumed | |
| ENV_2025_03_0560 | L1507 | sativa | CULTIVATED | FRA | 2025 | 4x | assumed | |
| ENV_2025_03_0561 | pnr33177_Lage | | CULTIVATED | NOR | 2025 | 4x | assumed | |
| ENV_2025_03_0562 | pnr33155_Lotte | | CULTIVATED | NOR | 2025 | 4x | assumed | |
| ENV_2025_03_0563 | pnr54315_Ludvig | | CULTIVATED | NOR | 2025 | 4x | assumed | |
| ENV_2025_03_0564 | pnr33679_MLL90-6 | | CULTIVATED | NOR | 2025 | 4x | assumed | |
| ENV_2025_03_0565 | ICC 137084 | sativa | UNCERTAIN | TJK | 2025 | 4x | assumed | PI673040 |
| ENV_2025_03_0566 | kaminuskura nagano | sativa | CULTIVATED | JPN | 2025 | 4x | assumed | |
| ENV_2025_03_0567 | ARM 057 | sativa | CULTIVATED | ARM | 2025 | 4x | assumed | W623836 |
| ENV_2025_03_0568 | r2n_luz_2024_2 | sativa | CULTIVATED | FRA | 2025 | 4x | assumed | |
| ENV_2025_03_0569 | LÃ¸Lu0934 | | CULTIVATED | NOR | 2025 | 4x | assumed | |
| ENV_2025_03_0570 | LÃ¸Lu0935 | | CULTIVATED | NOR | 2025 | 4x | assumed | |
| ENV_2025_03_0571 | LÃ¸Lu0936 | | CULTIVATED | NOR | 2025 | 4x | assumed | |
| ENV_2025_03_0572 | GnLu1541 | | CULTIVATED | NOR | 2025 | 4x | assumed | |
| ENV_2025_03_0573 | GnLu1542 | | CULTIVATED | NOR | 2025 | 4x | assumed | |
| ENV_2025_03_0574 | GnLu1543 | | CULTIVATED | NOR | 2025 | 4x | assumed | |

| code | name | taxon | status | country | batch | ploidy | ploidy_sorce | passportID |
|---|---|---|---|---|---|---|---|---|
| ENV_2025_03_0575 | GnLu1544 | | CULTIVATED | NOR | 2025 | 4x | assumed | |
| ENV_2025_03_0576 | GnLu1545 | | CULTIVATED | NOR | 2025 | 4x | assumed | |
| ENV_2025_04_0017 | PERUVIANSKAYA | sativa | CULTIVATED | PER | 2025 | 4x | assumed | APG6432 |
| ENV_2025_04_0018 | CPI 121619 | sativa | LANDRACE | DZA | 2025 | 4x | assumed | APG32081 |
| ENV_2025_04_0019 | Expedition 196.11 | falcata | WILD | KAZ | 2025 | 4x | assumed | APG84750 |
| ENV_2025_04_0021 | CREEPING LUCERNE | sativa | CULTIVATED | CAN | 2025 | 4x | assumed | APG467 |
| ENV_2025_04_0022 | CPI 125499 | varia | WILD | RUS | 2025 | 4x | assumed | APG28492 |
| ENV_2025_04_0023 | I 1864 | sativa | WILD | LBN | 2025 | 4x | assumed | APG19680 |
| ENV_2025_04_0024 | CPI 51017 | sativa | WILD | RUS | 2025 | 4x | assumed | APG32121 |
| ENV_2025_04_0025 | CPI 71964 | sativa | LANDRACE | IRN | 2025 | 4x | assumed | APG10147 |
| ENV_2025_04_0027 | DAYUSHAN | sativa | CULTIVATED | CHN | 2025 | 4x | assumed | APG37496 |
| ENV_2025_04_0028 | SA 42141 | sativa | LANDRACE | AZE | 2025 | 4x | assumed | APG42141 |
| ENV_2025_04_0029 | SA 35171 | sativa | WILD | IRN | 2025 | 4x | assumed | APG35171 |
| ENV_2025_04_0030 | 1 | sativa | WILD | PAK | 2025 | 4x | assumed | APG35172 |
| ENV_2025_04_0031 | SA 42208 | caerulea | WILD | AZE | 2025 | 2x | assumed | APG42208 |
| ENV_2025_04_0032 | 13396 | sativa | WILD | IND | 2025 | 4x | assumed | APG35141 |
| ENV_2025_04_0033 | VIR 51453 | falcata | WILD | RUS | 2025 | 4x | assumed | APG84270 |
| ENV_2025_04_0034 | Expedition 171.11 | falcata | WILD | KAZ | 2025 | 4x | assumed | APG84748 |
| ENV_2025_04_0035 | I 1165 | sativa | WILD | RUS | 2025 | 4x | assumed | APG10172 |
| ENV_2025_04_0036 | I 1162 | sativa | WILD | DZA | 2025 | 4x | assumed | APG10169 |
| ENV_2025_04_0037 | ALTAI | sativa | CULTIVATED | CHN | 2025 | 4x | assumed | APG37502 |
| ENV_2025_04_0039 | GANNONG NO. 4 | varia | CULTIVATED | CHN | 2025 | 4x | assumed | APG58573 |
| ENV_2025_04_0040 | YAZDY | sativa | CULTIVATED | SYR | 2025 | 4x | assumed | APG44989 |
| ENV_2025_04_0041 | HAIRY PERUVIAN | sativa | LANDRACE | USA | 2025 | 4x | assumed | APG8072 |
| ENV_2025_04_0042 | CTA048 | varia | CULTIVATED | AUS | 2025 | 4x | assumed | APG85036 |
| ENV_2025_04_0043 | SA 42316 | sativa | LANDRACE | AZE | 2025 | 4x | assumed | APG42316 |
| ENV_2025_04_0044 | ALTA SIERRA 5 | sativa | LANDRACE | CHL | 2025 | 4x | assumed | APG84280 |
| ENV_2025_04_0045 | I 1161 | sativa | WILD | TUN | 2025 | 4x | assumed | APG10168 |
| ENV_2025_04_0046 | 10 | sativa | WILD | RUS | 2025 | 4x | assumed | APG35139 |
| ENV_2025_04_0047 | YUXIAN | sativa | CULTIVATED | CHN | 2025 | 4x | assumed | APG37492 |
| ENV_2025_04_0048 | HERONSKAJA | sativa | CULTIVATED | RUS | 2025 | 4x | assumed | APG10186 |
| ENV_2025_04_0049 | MONSEFU | sativa | CULTIVATED | PER | 2025 | 4x | assumed | APG44982 |
| ENV_2025_04_0050 | CHANA | sativa | CULTIVATED | URY | 2025 | 4x | assumed | APG40189 |
| ENV_2025_04_0051 | SARK YONCASI | sativa | CULTIVATED | TUR | 2025 | 4x | assumed | APG7023 |
| ENV_2025_04_0052 | SANTA LUCE | sativa | CULTIVATED | ITA | 2025 | 4x | assumed | APG7064 |

| code | name | taxon | status | country | batch | ploidy | ploidy_sorce | passportID |
|---|---|---|---|---|---|---|---|---|
| ENV_2025_04_0053 | LIGUEN | sativa | CULTIVATED | CHL | 2025 | 4x | assumed | APG6508 |
| ENV_2025_04_0054 | CPI 18500 | sativa | WILD | CYP | 2025 | 4x | assumed | APG6270 |
| ENV_2025_04_0055 | I 1274 | sativa | LANDRACE | AFG | 2025 | 4x | assumed | APG19018 |
| ENV_2025_04_0056 | SIRSA TYPE 9 | sativa | CULTIVATED | IND | 2025 | 4x | assumed | APG35165 |
| ENV_2025_04_0057 | I 1863 | sativa | WILD | LBN | 2025 | 4x | assumed | APG12974 |
| ENV_2025_04_0058 | BAO DING | sativa | CULTIVATED | CHN | 2025 | 4x | assumed | APG35035 |
| ENV_2025_04_0059 | CPI 121618 | sativa | LANDRACE | DZA | 2025 | 4x | assumed | APG32085 |
| ENV_2025_04_0060 | VIR 38553 | varia | WILD | KAZ | 2025 | 4x | assumed | APG84272 |
| ENV_2025_04_0061 | CPI 71969 | sativa | WILD | IRN | 2025 | 4x | assumed | APG10152 |
| ENV_2025_04_0062 | Expedition 164.09 | falcata | WILD | KAZ | 2025 | 4x | assumed | APG84774 |
| ENV_2025_04_0063 | SABINA | sativa | CULTIVATED | ITA | 2025 | 4x | assumed | APG8994 |
| ENV_2025_04_0065 | KEW 867238 | varia | WILD | GEO | 2025 | 4x | assumed | APG84238 |
| ENV_2025_04_0066 | SA 42382 | caerulea | WILD | AZE | 2025 | 2x | assumed | APG42382 |
| ENV_2025_04_0067 | SA 45677 | sativa | UNCERTAIN | LBN | 2025 | 4x | assumed | APG45677 |
| ENV_2025_04_0068 | G 11315 | caerulea | UNCERTAIN | TUR | 2025 | 2x | assumed | APG43067 |
| ENV_2025_04_0070 | KEW 809395 | falcata | WILD | ITA | 2025 | 4x | assumed | APG857 |
| ENV_2025_04_0071 | SA 42211 | caerulea | WILD | AZE | 2025 | 2x | assumed | APG42211 |
| ENV_2025_04_0072 | SA 42333 | caerulea | WILD | AZE | 2025 | 2x | assumed | APG42333 |
| ENV_2025_04_0081 | SA 41949 | caerulea | WILD | AZE | 2025 | 2x | assumed | APG41949 |
| ENV_2025_04_0082 | VIR 23227 | falcata | WILD | RUS | 2025 | 4x | assumed | APG84264 |
| ENV_2025_04_0083 | Expedition 204.11 | falcata | WILD | KAZ | 2025 | 4x | assumed | APG84752 |
| ENV_2025_04_0084 | SARDI TEN SERIES 2 | sativa | CULTIVATED | AUS | 2025 | 4x | assumed | APG1047 |
| ENV_2025_04_0085 | 2017 | sativa | WILD | TUR | 2025 | 4x | assumed | APG37910 |
| ENV_2025_04_0086 | 67 | sativa | WILD | IRN | 2025 | 4x | assumed | APG35137 |
| ENV_2025_04_0087 | SA 41963 | caerulea | WILD | AZE | 2025 | 2x | assumed | APG41963 |
| ENV_2025_04_0088 | MIELGA | sativa | CULTIVATED | ESP | 2025 | 4x | assumed | APG6856 |
| ENV_2025_04_0089 | SA 38573 | falcata | WILD | KAZ | 2025 | 4x | assumed | APG38573 |
| ENV_2025_04_0090 | LÃ¸Lu8205 | NA | CULTIVATED | NOR | 2025 | 4x | assumed | |
| ENV_2025_04_0091 | Expedition 196.07 | caerulea | WILD | KAZ | 2025 | 2x | assumed | APG84836 |
| ENV_2025_04_0092 | Expedition 233.11 | falcata | WILD | KAZ | 2025 | 4x | assumed | APG84757 |
| ENV_2025_04_0093 | ALFA | sativa | CULTIVATED | SWE | 2025 | 4x | assumed | APG6858 |
| ENV_2025_04_0094 | CPI 71968 | sativa | LANDRACE | IRN | 2025 | 4x | assumed | APG10151 |
| ENV_2025_04_0095 | Expedition 399.03 | varia | WILD | KAZ | 2025 | 4x | assumed | APG84805 |
| ENV_2025_04_0096 | I1853 | varia | WILD | RUS | 2025 | 4x | assumed | APG32164 |
| ENV_2025_04_0097 | SA 35181 | sativa | WILD | DZA | 2025 | 4x | assumed | APG35181 |

| code | name | taxon | status | country | batch | ploidy | ploidy_sorce | passportID |
|---|---|---|---|---|---|---|---|---|
| ENV_2025_04_0098 | MADINI | sativa | CULTIVATED | SAU | 2025 | 4x | assumed | APG6883 |
| ENV_2025_04_0099 | LÃ¸Lu8205 | NA | CULTIVATED | NOR | 2025 | 4x | assumed | |
| ENV_2025_04_0100 | I 1165 | sativa | WILD | RUS | 2025 | 4x | assumed | APG10172 |
| ENV_2025_04_0101 | IFMI 2427 | sativa | WILD | OMN | 2025 | 4x | assumed | APG38322 |
| ENV_2025_04_0102 | YARKENDY TYPE | falcata | LANDRACE | IND | 2025 | 4x | assumed | APG43047 |
| ENV_2025_04_0103 | Expedition 36.11 | falcata | WILD | KAZ | 2025 | 4x | assumed | APG84734 |
| ENV_2025_04_0104 | CPI 43693 | sativa | WILD | RUS | 2025 | 4x | assumed | APG6511 |
| ENV_2025_04_0121 | CPI 56613 | varia | WILD | RUS | 2025 | 4x | assumed | APG6015 |
| ENV_2025_04_0122 | KUZBASSKAJA | varia | CULTIVATED | RUS | 2025 | 4x | assumed | APG10178 |
| ENV_2025_04_0123 | HUAYCHAMACA | sativa | CULTIVATED | PER | 2025 | 4x | assumed | APG7036 |
| ENV_2025_04_0124 | CPI 125000 | varia | WILD | RUS | 2025 | 4x | assumed | APG27712 |
| ENV_2025_04_0125 | SA 35161 | falcata | WILD | UKR | 2025 | 4x | assumed | APG35161 |
| ENV_2025_04_0126 | VIR 22104 | falcata | WILD | UKR | 2025 | 4x | assumed | APG84262 |
| ENV_2025_04_0127 | AL 103 | caerulea | WILD | TUR | 2025 | 2x | assumed | APG38052 |
| ENV_2025_04_0128 | Expedition 236.11 | falcata | WILD | KAZ | 2025 | 4x | assumed | APG84758 |
| ENV_2025_04_0129 | TEBOULBOU | sativa | CULTIVATED | TUN | 2025 | 4x | assumed | APG7080 |
| ENV_2025_04_0130 | SA 38728 | varia | WILD | KAZ | 2025 | 4x | assumed | APG38728 |
| ENV_2025_04_0131 | ALTA SIERRA | sativa | CULTIVATED | PER | 2025 | 4x | assumed | APG7034 |
| ENV_2025_04_0132 | SA 40110 | varia | WILD | KAZ | 2025 | 4x | assumed | APG40110 |
| ENV_2025_04_0133 | Expedition 304.03 | varia | WILD | KAZ | 2025 | 4x | assumed | APG84797 |
| ENV_2025_04_0134 | QINGYANG | sativa | CULTIVATED | CHN | 2025 | 4x | assumed | APG37498 |
| ENV_2025_04_0135 | I 1463 | caerulea | WILD | IRN | 2025 | 2x | assumed | APG16457 |
| ENV_2025_04_0136 | CPI 139640 | sativa | WILD | CAN | 2025 | 4x | assumed | APG40633 |
| ENV_2025_04_0137 | FLORA | sativa | CULTIVATED | RUS | 2025 | 4x | assumed | APG8302 |
| ENV_2025_04_0138 | CPI 71954 | sativa | LANDRACE | IRN | 2025 | 4x | assumed | APG10138 |
| ENV_2025_04_0139 | Expedition 117.02 | varia | WILD | KAZ | 2025 | 4x | assumed | APG84826 |
| ENV_2025_04_0140 | WU GONG | varia | CULTIVATED | CHN | 2025 | 4x | assumed | APG35034 |
| ENV_2025_04_0141 | SA 38675 | falcata | WILD | KAZ | 2025 | 4x | assumed | APG38675 |
| ENV_2025_04_0142 | CPI 32059 | sativa | WILD | PER | 2025 | 4x | assumed | APG6435 |
| ENV_2025_04_0143 | SA 42116 | sativa | WILD | AZE | 2025 | 4x | assumed | APG42116 |
| ENV_2025_04_0144 | SA 32115 | sativa | LANDRACE | IND | 2025 | 4x | assumed | APG32115 |
| ENV_2025_04_0145 | CPI 56635 | varia | WILD | RUS | 2025 | 4x | assumed | APG6037 |
| ENV_2025_04_0146 | MAGNIF NO. 1 | sativa | CULTIVATED | ARG | 2025 | 4x | assumed | APG6412 |
| ENV_2025_04_0147 | ADYTA | sativa | CULTIVATED | ESP | 2025 | 4x | assumed | APG34985 |
| ENV_2025_04_0148 | ALTA SIERRA | sativa | CULTIVATED | CHL | 2025 | 4x | assumed | APG7051 |

| code | name | taxon | status | country | batch | ploidy | ploidy_sorce | passportID |
|---|---|---|---|---|---|---|---|---|
| ENV_2025_04_0151 | NEFTA (PAU) | sativa | CULTIVATED | TUN | 2025 | 4x | assumed | APG7070 |
| ENV_2025_04_0152 | CPI 56617 | varia | WILD | RUS | 2025 | 4x | assumed | APG6019 |
| ENV_2025_04_0153 | PI 172433 | sativa | WILD | TUR | 2025 | 4x | assumed | APG37405 |
| ENV_2025_04_0154 | CTA006 | varia | CULTIVATED | AUS | 2025 | 4x | assumed | APG84294 |
| ENV_2025_04_0155 | ZANJANI | sativa | CULTIVATED | AUS | 2025 | 4x | assumed | APG38098 |
| ENV_2025_04_0156 | IFMI 2204 | varia | WILD | SDN | 2025 | 4x | assumed | APG38265 |
| ENV_2025_04_0157 | GUIJA | sativa | CULTIVATED | ZAF | 2025 | 4x | assumed | APG6877 |
| ENV_2025_04_0158 | CTA010 | sativa | CULTIVATED | NA | 2025 | 4x | assumed | APG85046 |
| ENV_2025_04_0159 | ALTA SIERRA 1 | sativa | LANDRACE | CHL | 2025 | 4x | assumed | APG84276 |
| ENV_2025_04_0160 | CPI 121621 | sativa | LANDRACE | DZA | 2025 | 4x | assumed | APG32082 |
| ENV_2025_04_0161 | KEW 867272 | varia | WILD | GEO | 2025 | 4x | assumed | APG84242 |
| ENV_2025_04_0162 | SA 35366 | falcata | WILD | KAZ | 2025 | 4x | assumed | APG35366 |
| ENV_2025_04_0163 | SA 43101 | varia | WILD | TUR | 2025 | 4x | assumed | APG43101 |
| ENV_2025_04_0164 | SA 43146 | sativa | WILD | IRN | 2025 | 4x | assumed | APG43146 |
| ENV_2025_04_0165 | SA 40124 | falcata | WILD | KAZ | 2025 | 4x | flow cytometry | APG40124 |
| ENV_2025_04_0166 | VIR 11712 | falcata | WILD | KAZ | 2025 | 4x | assumed | APG84271 |
| ENV_2025_04_0167 | SA 43062 | caerulea | LANDRACE | RUS | 2025 | 2x | assumed | APG43062 |
| ENV_2025_04_0168 | SA 32106 | falcata | WILD | ROU | 2025 | 4x | assumed | APG32106 |
| ENV_2025_04_0169 | SA 43088 | caerulea | WILD | TUR | 2025 | 2x | assumed | APG43088 |
| ENV_2025_04_0170 | SA 38505 | sativa | WILD | KAZ | 2025 | 4x | assumed | APG38505 |
| ENV_2025_04_0171 | SA 43106 | caerulea | WILD | GEO | 2025 | 2x | assumed | APG43106 |
| ENV_2025_04_0172 | SA 43065 | caerulea | WILD | KAZ | 2025 | 2x | assumed | APG43065 |
| ENV_2025_04_0173 | KIZLIARSKAJA | caerulea | UNCERTAIN | RUS | 2025 | 2x | assumed | APG37599 |
| ENV_2025_04_0175 | SA 40181 | varia | WILD | KAZ | 2025 | 2x | flow cytometry | APG40181 |
| ENV_2025_04_0176 | SA 40167 | falcata | WILD | KAZ | 2025 | 2x | flow cytometry | APG40167 |
| ENV_2025_04_0201 | SA 43100 | caerulea | WILD | TUR | 2025 | 2x | assumed | APG84289-94 |
| ENV_2025_04_0202 | SA 43089 | sativa | WILD | TUR | 2025 | 4x | assumed | APG84289-95 |
| ENV_2025_04_0203 | NOMAD | sativa | CULTIVATED | USA | 2025 | 4x | assumed | APG84289-96 |
| ENV_2025_04_0204 | SA 35367 | falcata | WILD | KAZ | 2025 | 4x | assumed | APG84289-97 |
| ENV_2025_04_0205 | KEW 867397 | sativa | WILD | GEO | 2025 | 4x | assumed | APG84289-98 |
| ENV_2025_04_0206 | SA 40183 | falcata | WILD | KAZ | 2025 | 2x | flow cytometry | APG84289-99 |
| ENV_2025_04_0207 | SA 38945 | varia | WILD | KAZ | 2025 | 4x | assumed | APG84289-100 |
| ENV_2025_04_0208 | SA 38573 | falcata | WILD | KAZ | 2025 | 4x | assumed | APG38677 |
| ENV_2025_04_0209 | RHIZOMA | sativa | CULTIVATED | USA | 2025 | 4x | assumed | K358-263 |
| ENV_2025_04_0210 | SA 42110 | sativa | LANDRACE | AZE | 2025 | 4x | assumed | K358-284 |

| code | name | taxon | status | country | batch | ploidy | ploidy_sorce | passportID |
|---|---|---|---|---|---|---|---|---|
| ENV_2025_04_0211 | 2 | sativa | WILD | SAU | 2025 | 4x | assumed | K358-296 |
| ENV_2025_04_0212 | SA 42384 | sativa | LANDRACE | AZE | 2025 | 4x | assumed | K358-307 |
| ENV_2025_04_0213 | SA 42350 | sativa | WILD | AZE | 2025 | 4x | assumed | K358-348 |
| ENV_2025_04_0214 | VELA | sativa | CULTIVATED | DNK | 2025 | 4x | assumed | K358-350 |
| ENV_2025_04_0215 | SA 40168 | varia | WILD | KAZ | 2025 | 2x | flow cytometry | K358-384 |
| ENV_2025_04_0216 | TAMBO | sativa | CULTIVATED | PER | 2025 | 4x | assumed | K358-388 |
| ENV_2025_04_0217 | SA 42262 | caerulea | WILD | AZE | 2025 | 2x | assumed | APG84289-30 |
| ENV_2025_04_0218 | KHARJI | sativa | UNCERTAIN | SAU | 2025 | 4x | assumed | APG84289-31 |
| ENV_2025_04_0220 | SA 41965 | sativa | LANDRACE | AZE | 2025 | 4x | assumed | APG84289-33 |
| ENV_2025_04_0221 | SA 36197 | falcata | WILD | GRC | 2025 | 4x | assumed | APG84289-34 |
| ENV_2025_04_0222 | SA 40127 | falcata | WILD | KAZ | 2025 | 2x | flow cytometry | APG84289-35 |
| ENV_2025_04_0223 | VIR 8012 | varia | WILD | RUS | 2025 | 4x | assumed | APG84289-36 |
| ENV_2025_04_0224 | SA 43115 | varia | LANDRACE | GEO | 2025 | 4x | assumed | APG84289-37 |
| ENV_2025_04_0225 | PANNONICA | sativa | CULTIVATED | SRB | 2025 | 4x | assumed | APG43100 |
| ENV_2025_04_0227 | I 1866 | sativa | WILD | GRC | 2025 | 4x | assumed | APG1247 |
| ENV_2025_04_0228 | CTA041 | varia | CULTIVATED | AUS | 2025 | 4x | assumed | APG35367 |
| ENV_2025_04_0230 | KEW 867205 | falcata | WILD | GEO | 2025 | 4x | assumed | APG40183 |
| ENV_2025_04_0231 | ESTANZUELA CHANA | sativa | CULTIVATED | URY | 2025 | 4x | assumed | APG38945 |
| ENV_2025_04_0232 | SHANBEI | sativa | CULTIVATED | CHN | 2025 | 4x | assumed | APG38573 |
| ENV_2025_04_0233 | CPI 16601 | sativa | WILD | PRT | 2025 | 4x | assumed | APG464 |
| ENV_2025_04_0234 | SA 32118 | sativa | WILD | EGY | 2025 | 4x | assumed | APG42110 |
| ENV_2025_04_0235 | I 1470 | sativa | WILD | RUS | 2025 | 4x | assumed | APG35144 |
| ENV_2025_04_0236 | SM-9809 | varia | CULTIVATED | CHN | 2025 | 4x | assumed | APG42384 |
| ENV_2025_04_0237 | SA 35969 | varia | WILD | GRC | 2025 | 4x | assumed | APG42350 |
| ENV_2025_04_0238 | CPI 50179 | sativa | WILD | ESP | 2025 | 4x | assumed | APG61557 |
| ENV_2025_04_0239 | SA 32077 | sativa | WILD | SAU | 2025 | 4x | assumed | APG40168 |
| ENV_2025_04_0240 | CRIOULA | sativa | CULTIVATED | URY | 2025 | 4x | assumed | APG7039 |
| ENV_2025_04_0241 | SOUDAN | sativa | CULTIVATED | TUN | 2025 | 4x | assumed | APG42262 |
| ENV_2025_04_0242 | SA 42134 | sativa | LANDRACE | AZE | 2025 | 4x | assumed | APG6884 |
| ENV_2025_04_0243 | CTA045 | sativa | CULTIVATED | AUS | 2025 | 4x | assumed | APG84088 |
| ENV_2025_04_0244 | GANMOUCH | sativa | CULTIVATED | TUN | 2025 | 4x | assumed | APG41965 |
| ENV_2025_04_0246 | SA 35148 | sativa | LANDRACE | MAR | 2025 | 4x | assumed | APG40127 |
| ENV_2025_04_0247 | SA 43008 | sativa | WILD | TUR | 2025 | 4x | assumed | APG84263 |
| ENV_2025_04_0248 | CTA005 | sativa | CULTIVATED | AUS | 2025 | 4x | assumed | APG43115 |
| ENV_2025_04_0249 | SA 43103 | sativa | WILD | RUS | 2025 | 4x | assumed | APG6955 |

| code | name | taxon | status | country | batch | ploidy | ploidy_sorce | passportID |
|---|---|---|---|---|---|---|---|---|
| ENV_2025_04_0250 | CASALINA | sativa | CULTIVATED | ITA | 2025 | 4x | assumed | APG85026 |
| ENV_2025_04_0251 | SA 38833 | falcata | WILD | KAZ | 2025 | 4x | assumed | APG12980 |
| ENV_2025_04_0252 | Expedition 27.11 | falcata | WILD | KAZ | 2025 | 4x | assumed | APG85030 |
| ENV_2025_04_0253 | Expedition 346.03 | varia | WILD | KAZ | 2025 | 4x | assumed | APG85029 |
| ENV_2025_04_0254 | Expedition 350.02 | caerulea | WILD | KAZ | 2025 | 2x | assumed | APG84235 |
| ENV_2025_04_0256 | KEW 809384 | falcata | WILD | GRC | 2025 | 4x | assumed | APG37511 |
| ENV_2025_04_0257 | Expedition 11.03 | varia | WILD | KAZ | 2025 | 4x | assumed | APG6956 |
| ENV_2025_04_0258 | SA 38516 | varia | WILD | KAZ | 2025 | 4x | assumed | APG32118 |
| ENV_2025_04_0259 | Expedition 55.09 | falcata | WILD | KAZ | 2025 | 4x | assumed | APG16464 |
| ENV_2025_04_0260 | SA 42320 | caerulea | WILD | AZE | 2025 | 2x | assumed | APG38332 |
| ENV_2025_04_0261 | SA 40121 | varia | WILD | KAZ | 2025 | 2x | flow cytometry | APG35969 |
| ENV_2025_04_0262 | SA 42322 | caerulea | WILD | AZE | 2025 | 2x | assumed | APG6592 |
| ENV_2025_04_0263 | SA 40175 | falcata | WILD | KAZ | 2025 | 2x | flow cytometry | APG32077 |
| ENV_2025_04_0264 | VIR 44050 | falcata | WILD | RUS | 2025 | 4x | assumed | APG40188 |
| ENV_2025_04_0265 | KEW 858810 | caerulea | WILD | AZE | 2025 | 2x | assumed | APG7068 |
| ENV_2025_04_0266 | VARSAT | sativa | CULTIVATED | ARG | 2025 | 4x | assumed | APG42134 |
| ENV_2025_04_0267 | LÃ¸Lu8714 | NA | CULTIVATED | NOR | 2025 | 4x | assumed | APG85034 |
| ENV_2025_04_0268 | MLL90-3 | NA | CULTIVATED | NOR | 2025 | 4x | assumed | APG7079 |
| ENV_2025_04_0269 | Expedition 124.11 | falcata | WILD | KAZ | 2025 | 4x | assumed | APG84288 |
| ENV_2025_04_0271 | SA 42337 | caerulea | WILD | AZE | 2025 | 2x | assumed | APG43008 |
| ENV_2025_04_0280 | SA 38677 | varia | WILD | KAZ | 2025 | 4x | assumed | APG856 |
| ENV_2025_04_0289 | LÃ¸Lu9820 | NA | CULTIVATED | NOR | 2025 | 4x | assumed | |
| ENV_2025_04_0290 | MONSEFU | sativa | CULTIVATED | PER | 2025 | 4x | assumed | APG44982 |
| ENV_2025_04_0291 | SA 40125 | varia | WILD | KAZ | 2025 | 2x | flow cytometry | APG40125 |
| ENV_2025_04_0292 | I 1459 | sativa | WILD | IRN | 2025 | 4x | assumed | APG16453 |
| ENV_2025_04_0293 | CPI 139757 | sativa | WILD | CAN | 2025 | 4x | assumed | APG40743 |
| ENV_2025_04_0295 | SA 42366 | caerulea | WILD | AZE | 2025 | 2x | assumed | APG42366 |
| ENV_2025_04_0296 | SA 38757 | falcata | WILD | KAZ | 2025 | 4x | assumed | APG38757 |
| ENV_2025_04_0297 | I 1452 | sativa | WILD | IRN | 2025 | 4x | assumed | APG16446 |
| ENV_2025_04_0298 | VIR 15397 | falcata | WILD | RUS | 2025 | 4x | assumed | APG84265 |
| ENV_2025_04_0299 | SA 43118 | sativa | WILD | PAK | 2025 | 4x | assumed | APG43118 |
| ENV_2025_04_0300 | SA 44103 | falcata | WILD | CHN | 2025 | 4x | assumed | APG44103 |
| ENV_2025_04_0301 | CPI 56636 | varia | WILD | RUS | 2025 | 4x | assumed | APG6038 |
| ENV_2025_04_0302 | Expedition 130.11 | falcata | WILD | KAZ | 2025 | 4x | assumed | APG84744 |
| ENV_2025_04_0304 | SA 38635 | falcata | WILD | KAZ | 2025 | 4x | assumed | APG38635 |

| code | name | taxon | status | country | batch | ploidy | ploidy_sorce | passportID |
|---|---|---|---|---|---|---|---|---|
| ENV_2025_04_0305 | GANNONG NO. 9 | varia | CULTIVATED | CHN | 2025 | 4x | assumed | APG58576 |
| ENV_2025_04_0306 | YIMENG | sativa | UNCERTAIN | CHN | 2025 | 4x | assumed | APG36733 |
| ENV_2025_04_0307 | AFRICAN 9220 | sativa | LANDRACE | MAR | 2025 | 4x | assumed | APG7939 |
| ENV_2025_04_0308 | SA 39208 | sativa | WILD | PRT | 2025 | 4x | assumed | APG39208 |
| ENV_2025_04_0310 | HEXI | sativa | CULTIVATED | CHN | 2025 | 4x | assumed | APG37512 |
| ENV_2025_04_0311 | G 2013 | caerulea | UNCERTAIN | AFG | 2025 | 2x | assumed | APG43069 |
| ENV_2025_04_0312 | 224.FAO.51.914 | sativa | WILD | PAK | 2025 | 4x | assumed | APG44992 |
| ENV_2025_04_0329 | SA 43087 | caerulea | WILD | TUR | 2025 | 2x | assumed | APG43087 |
| ENV_2025_04_0330 | SA 38846 | falcata | WILD | KAZ | 2025 | 4x | assumed | APG38846 |
| ENV_2025_04_0332 | PGR 2478 | caerulea | UNCERTAIN | UZB | 2025 | 2x | assumed | APG43075 |
| ENV_2025_04_0333 | SA 40144 | varia | WILD | KAZ | 2025 | 2x | flow cytometry | APG40144 |
| ENV_2025_04_0334 | Expedition 220.11 | falcata | WILD | KAZ | 2025 | 4x | assumed | APG84755 |
| ENV_2025_04_0335 | Expedition 140.11 | falcata | WILD | KAZ | 2025 | 4x | assumed | APG84745 |
| ENV_2025_04_0337 | ZHAODONG | sativa | CULTIVATED | CHN | 2025 | 4x | assumed | APG37490 |
| ENV_2025_04_0338 | SA 42179 | sativa | WILD | AZE | 2025 | 4x | assumed | APG42179 |
| ENV_2025_04_0339 | MARUSINSKAJA 425 | varia | UNCERTAIN | RUS | 2025 | 4x | assumed | APG6016 |
| ENV_2025_04_0340 | SM-9808 | sativa | CULTIVATED | CHN | 2025 | 4x | assumed | APG38331 |
| ENV_2025_04_0341 | DEDINOVSKAYA | falcata | UNCERTAIN | RUS | 2025 | 4x | assumed | APG35163 |
| ENV_2025_04_0342 | SU 1414 | sativa | UNCERTAIN | CHN | 2025 | 4x | assumed | APG36740 |
| ENV_2025_04_0343 | DEMNAT | sativa | CULTIVATED | MAR | 2025 | 4x | assumed | APG6660 |
| ENV_2025_04_0344 | ADONIS | sativa | CULTIVATED | ROU | 2025 | 4x | assumed | APG35156 |
| ENV_2025_04_0345 | TIANSHUI | sativa | CULTIVATED | CHN | 2025 | 4x | assumed | APG37515 |
| ENV_2025_04_0346 | I 1164 | sativa | WILD | TUN | 2025 | 4x | assumed | APG10171 |
| ENV_2025_04_0347 | CPI 125007 | sativa | WILD | GEO | 2025 | 4x | assumed | APG27714 |
| ENV_2025_04_0348 | SA 42289 | caerulea | WILD | AZE | 2025 | 2x | assumed | APG42289 |
| ENV_2025_04_0349 | NEIMENG ZHUNGEER | varia | CULTIVATED | CHN | 2025 | 4x | assumed | APG37503 |
| ENV_2025_04_0350 | SA 43098 | caerulea | WILD | TUR | 2025 | 2x | assumed | APG43098 |
| ENV_2025_04_0351 | SA 43627 | falcata | WILD | RUS | 2025 | 4x | assumed | APG43627 |
| ENV_2025_04_0352 | Expedition 86.11 | varia | WILD | KAZ | 2025 | 4x | assumed | APG84778 |
| ENV_2025_04_0353 | CTA007 | sativa | CULTIVATED | NA | 2025 | 4x | assumed | APG85043 |
| ENV_2025_04_0354 | CPI 53055 | sativa | WILD | UKR | 2025 | 4x | assumed | APG6756 |
| ENV_2025_04_0355 | SA 38943 | falcata | WILD | KAZ | 2025 | 4x | assumed | APG38943 |
| ENV_2025_04_0356 | LOCALE | sativa | LANDRACE | ITA | 2025 | 4x | assumed | APG8523 |
| ENV_2025_04_0357 | CRIOULA - BRAZISUL | sativa | CULTIVATED | BRA | 2025 | 4x | assumed | APG19158 |
| ENV_2025_04_0358 | LONGDONG | sativa | UNCERTAIN | CHN | 2025 | 4x | assumed | APG36761 |

| code | name | taxon | status | country | batch | ploidy | ploidy_sorce | passportID |
|---|---|---|---|---|---|---|---|---|
| ENV_2025_04_0359 | CPI 56641 | falcata | WILD | RUS | 2025 | 4x | assumed | APG6043 |
| ENV_2025_04_0360 | SARDI SEVEN SERIES 2 | sativa | CULTIVATED | AUS | 2025 | 4x | assumed | APG1046 |
| ENV_2025_04_0361 | CREEPING | sativa | WILD | CHN | 2025 | 4x | assumed | APG45644 |
| ENV_2025_04_0362 | SA 38901 | falcata | WILD | KAZ | 2025 | 4x | assumed | APG38901 |
| ENV_2025_04_0363 | 12835 | sativa | WILD | AFG | 2025 | 4x | assumed | APG35170 |
| ENV_2025_04_0364 | G 20104 | NA | UNCERTAIN | UZB | 2025 | 4x | assumed | APG43074 |
| ENV_2025_04_0365 | LUZERNE DE LERIDA | sativa | CULTIVATED | USA | 2025 | 4x | assumed | APG44937 |
| ENV_2025_04_0366 | EGYPTIAN 2 | sativa | CULTIVATED | SAU | 2025 | 4x | assumed | APG34822 |
| ENV_2025_04_0367 | CPI 125489 | varia | WILD | RUS | 2025 | 4x | assumed | APG32090 |
| ENV_2025_04_0368 | CPI 53083 | varia | WILD | ESP | 2025 | 4x | assumed | APG6857 |
| ENV_2025_04_0370 | SUPREME 13R | sativa | CULTIVATED | SAU | 2025 | 4x | assumed | APG40612 |
| ENV_2025_04_0371 | GONGNONG NO 1 | sativa | CULTIVATED | CHN | 2025 | 4x | assumed | APG37488 |
| ENV_2025_04_0372 | AURORA | sativa | CULTIVATED | AUS | 2025 | 4x | assumed | APG35228 |
| ENV_2025_04_0373 | ECOTIPS DE ZONA | sativa | CULTIVATED | ARG | 2025 | 4x | assumed | APG7089 |
| ENV_2025_04_0374 | SAN PEDRO | sativa | CULTIVATED | PER | 2025 | 4x | assumed | APG7038 |
| ENV_2025_04_0375 | SA 45672 | sativa | LANDRACE | MAR | 2025 | 4x | assumed | APG45672 |
| ENV_2025_04_0376 | KROIOLA | sativa | CULTIVATED | URY | 2025 | 4x | assumed | APG39308 |
| ENV_2025_04_0377 | SA 42199 | caerulea | WILD | AZE | 2025 | 2x | assumed | APG42199 |
| ENV_2025_04_0378 | SA 43085 | caerulea | WILD | KAZ | 2025 | 2x | assumed | APG43085 |
| ENV_2025_04_0379 | SA 40601 | caerulea | WILD | TUR | 2025 | 2x | assumed | APG40601 |
| ENV_2025_04_0380 | SA 38799 | falcata | WILD | KAZ | 2025 | 4x | assumed | APG38799 |
| ENV_2025_04_0381 | SA 40138 | varia | WILD | KAZ | 2025 | 4x | assumed | APG40138 |
| ENV_2025_04_0382 | PGR 2474 | caerulea | UNCERTAIN | IRN | 2025 | 2x | assumed | APG43070 |
| ENV_2025_04_0383 | SA 40135 | varia | WILD | KAZ | 2025 | 4x | flow cytometry | APG40135 |
| ENV_2025_04_0384 | KEW 867445 | caerulea | WILD | GEO | 2025 | 2x | assumed | APG84256 |
| ENV_2025_04_0385 | SA 40169 | varia | WILD | KAZ | 2025 | 4x | assumed | APG40169 |
| ENV_2025_04_0387 | SA 42138 | caerulea | WILD | AZE | 2025 | 2x | assumed | APG42138 |
| ENV_2025_04_0388 | SA 38763 | falcata | WILD | KAZ | 2025 | 4x | assumed | APG38763 |
| ENV_2025_04_0390 | SA 38696 | falcata | WILD | KAZ | 2025 | 4x | assumed | APG38696 |
| ENV_2025_04_0391 | SA 43040 | falcata | UNCERTAIN | ISR | 2025 | 4x | assumed | APG43040 |
| ENV_2025_04_0392 | SA 40162 | varia | WILD | KAZ | 2025 | 4x | assumed | APG40162 |
| ENV_2025_04_0393 | SA 43041 | caerulea | WILD | TUR | 2025 | 2x | assumed | APG43041 |
| ENV_2025_04_0394 | SA 42144 | caerulea | WILD | AZE | 2025 | 2x | assumed | APG42144 |
| ENV_2025_04_0395 | SA 38600 | falcata | WILD | KAZ | 2025 | 4x | assumed | APG38600 |
| ENV_2025_04_0396 | R 118 | falcata | WILD | ROU | 2025 | 4x | assumed | APG35185 |

| code | name | taxon | status | country | batch | ploidy | ploidy_sorce | passportID |
|---|---|---|---|---|---|---|---|---|
| ENV_2025_04_0397 | SA 34251 | sativa | WILD | AUS | 2025 | 4x | assumed | APG34251 |
| ENV_2025_04_0398 | CPI 53037 | sativa | UNCERTAIN | DZA | 2025 | 4x | assumed | APG6772 |
| ENV_2025_04_0399 | SA 38707 | falcata | WILD | KAZ | 2025 | 4x | assumed | APG38707 |
| ENV_2025_04_0400 | KEW 867423 | caerulea | WILD | GEO | 2025 | 2x | assumed | APG84255 |
| ENV_2025_04_0401 | GnLu1542 | NA | CULTIVATED | NOR | 2025 | 4x | assumed | |
| ENV_2025_04_0402 | PERUVIANSKAYA | sativa | CULTIVATED | PER | 2025 | 4x | assumed | APG6432 |
| ENV_2025_04_0403 | IRAQI | sativa | CULTIVATED | SAU | 2025 | 4x | assumed | APG34821 |
| ENV_2025_04_0404 | I 1462 | sativa | WILD | IRN | 2025 | 4x | assumed | APG16456 |
| ENV_2025_04_0405 | IFMI 2183 | varia | WILD | TUR | 2025 | 4x | assumed | APG38262 |
| ENV_2025_04_0407 | SALAGRIN | sativa | CULTIVATED | ARG | 2025 | 4x | assumed | APG7031 |
| ENV_2025_04_0408 | ALTA SIERRA 2 | sativa | LANDRACE | CHL | 2025 | 4x | assumed | APG84277 |
| ENV_2025_04_0409 | CPI 71960 | sativa | WILD | IRN | 2025 | 4x | assumed | APG10143 |
| ENV_2025_04_0410 | I 1465 | caerulea | WILD | IRN | 2025 | 2x | assumed | APG16459 |
| ENV_2025_04_0411 | SA 40112 | varia | WILD | KAZ | 2025 | 2x | flow cytometry | APG40112 |
| ENV_2025_04_0412 | CPI 125488 | varia | WILD | RUS | 2025 | 4x | assumed | APG28487 |
| ENV_2025_04_0413 | SA 42231 | caerulea | WILD | AZE | 2025 | 2x | assumed | APG42231 |
| ENV_2025_04_0414 | SA 43081 | caerulea | WILD | KAZ | 2025 | 2x | assumed | APG43081 |
| ENV_2025_04_0415 | SA 41964 | varia | LANDRACE | AZE | 2025 | 4x | assumed | APG41964 |
| ENV_2025_04_0416 | Expedition 358.03 | varia | WILD | KAZ | 2025 | 4x | assumed | APG84801 |
| ENV_2025_04_0433 | Expedition 184.11 | falcata | WILD | KAZ | 2025 | 4x | assumed | APG84749 |
| ENV_2025_04_0435 | Expedition 104.11 | falcata | WILD | KAZ | 2025 | 4x | assumed | APG84740 |
| ENV_2025_04_0436 | SA 32549 | varia | WILD | RUS | 2025 | 4x | assumed | APG32549 |
| ENV_2025_04_0437 | SA 38744 | falcata | WILD | KAZ | 2025 | 4x | assumed | APG38744 |
| ENV_2025_04_0438 | I 731 | caerulea | WILD | RUS | 2025 | 2x | assumed | APG6918 |
| ENV_2025_04_0439 | SA 43621 | caerulea | WILD | RUS | 2025 | 2x | assumed | APG43621 |
| ENV_2025_04_0440 | SA 43625 | falcata | WILD | UKR | 2025 | 4x | assumed | APG43625 |
| ENV_2025_04_0441 | CREOULA | sativa | CULTIVATED | URY | 2025 | 4x | assumed | APG35032 |
| ENV_2025_04_0443 | KEW 867386 | sativa | WILD | GEO | 2025 | 4x | assumed | APG84252 |
| ENV_2025_04_0444 | LIECHTENSTEIN | sativa | UNCERTAIN | AUT | 2025 | 4x | assumed | APG8522 |
| ENV_2025_04_0445 | G 13557 | caerulea | WILD | TUR | 2025 | 2x | assumed | APG43135 |
| ENV_2025_04_0446 | SA 43010 | varia | WILD | TUR | 2025 | 4x | assumed | APG43010 |
| ENV_2025_04_0447 | SA 37903 | caerulea | WILD | RUS | 2025 | 2x | assumed | APG37903 |
| ENV_2025_04_0448 | SA 38785 | varia | WILD | KAZ | 2025 | 4x | assumed | APG38785 |
| ENV_2025_04_0449 | KEW 867249 | varia | WILD | GEO | 2025 | 4x | assumed | APG84239 |
| ENV_2025_04_0450 | I1852 | falcata | WILD | CHN | 2025 | 4x | assumed | APG32163 |

| code | name | taxon | status | country | batch | ploidy | ploidy_sorce | passportID |
|---|---|---|---|---|---|---|---|---|
| ENV_2025_04_0451 | TASKENTSKAJA 1 | sativa | CULTIVATED | UZB | 2025 | 4x | assumed | APG12090 |
| ENV_2025_04_0452 | Expedition 187.07 | caerulea | WILD | KAZ | 2025 | 2x | assumed | APG84834 |
| ENV_2025_04_0453 | JE 075 | sativa | WILD | TUR | 2025 | 4x | assumed | APG37904 |
| ENV_2025_04_0454 | K 1545 | sativa | WILD | IRN | 2025 | 4x | assumed | APG35192 |
| ENV_2025_04_0455 | WUDI | sativa | CULTIVATED | CHN | 2025 | 4x | assumed | APG37493 |
| ENV_2025_04_0456 | Expedition 228.11 | falcata | WILD | KAZ | 2025 | 4x | assumed | APG84756 |
| ENV_2025_04_0458 | CHIZA | varia | LANDRACE | CHN | 2025 | 4x | assumed | APG84281 |
| ENV_2025_04_0459 | SA 40118 | varia | WILD | KAZ | 2025 | 4x | flow cytometry | APG40118 |
| ENV_2025_04_0460 | ALTA SIERRA 3 | sativa | LANDRACE | CHL | 2025 | 4x | assumed | APG84278 |
| ENV_2025_04_0463 | SA 38653 | sativa | WILD | KAZ | 2025 | 4x | assumed | APG38653 |
| ENV_2025_04_0465 | RAMBLER | sativa | CULTIVATED | RUS | 2025 | 4x | assumed | APG10078 |
| ENV_2025_04_0466 | CTA011 | sativa | CULTIVATED | NA | 2025 | 4x | assumed | APG85047 |
| ENV_2025_04_0467 | CPI 14529 | sativa | LANDRACE | MAR | 2025 | 4x | assumed | APG6653 |
| ENV_2025_04_0468 | SEL. MANFREDI | sativa | CULTIVATED | ARG | 2025 | 4x | assumed | APG7090 |
| ENV_2025_04_0469 | ANNIRSKAYA | sativa | UNCERTAIN | RUS | 2025 | 4x | assumed | APG6998 |
| ENV_2025_04_0470 | GANNONG NO 3 | sativa | UNCERTAIN | CHN | 2025 | 4x | assumed | APG36739 |
| ENV_2025_04_0471 | CTA004 | sativa | CULTIVATED | AUS | 2025 | 4x | assumed | APG84292 |
| ENV_2025_04_0472 | TURKESTAN 15 | sativa | LANDRACE | KAZ | 2025 | 4x | assumed | APG84287 |
| ENV_2025_04_0473 | SA 38611 | sativa | WILD | KAZ | 2025 | 4x | assumed | APG38611 |
| ENV_2025_04_0475 | IFMI 2134 | sativa | WILD | EGY | 2025 | 4x | assumed | APG38247 |
| ENV_2025_04_0476 | I 993 | sativa | WILD | MAR | 2025 | 4x | assumed | APG7957 |
| ENV_2025_04_0477 | G 1302 | sativa | LANDRACE | AFG | 2025 | 4x | assumed | APG35169 |
| ENV_2025_04_0479 | SA 32104 | sativa | WILD | SAU | 2025 | 4x | assumed | APG32104 |
| ENV_2025_04_0480 | CPI 32049 | sativa | LANDRACE | MEX | 2025 | 4x | assumed | APG6714 |
| ENV_2025_04_0481 | SA 35145 | sativa | WILD | SAU | 2025 | 4x | assumed | APG35175 |
| ENV_2025_04_0482 | CTA009 | sativa | CULTIVATED | NA | 2025 | 4x | assumed | APG42143 |
| ENV_2025_04_0483 | ALTA SIERRA 4 | sativa | LANDRACE | CHL | 2025 | 4x | assumed | APG35174 |
| ENV_2025_04_0484 | MOCHE | sativa | CULTIVATED | PER | 2025 | 4x | assumed | APG34828 |
| ENV_2025_04_0485 | CPI 121617 | sativa | LANDRACE | DZA | 2025 | 4x | assumed | APG45669 |
| ENV_2025_04_0486 | OMSKAYA 2251 | varia | CULTIVATED | RUS | 2025 | 4x | assumed | APG6925 |
| ENV_2025_04_0487 | TAI MOU SI | sativa | CULTIVATED | CHN | 2025 | 4x | assumed | APG84289 |
| ENV_2025_04_0488 | SA 38690 | varia | WILD | KAZ | 2025 | 4x | assumed | APG85010 |
| ENV_2025_04_0489 | LÃ¸Lu8915 | NA | CULTIVATED | NOR | 2025 | 4x | assumed | APG12090 |
| ENV_2025_04_0490 | LÃ¸Lu8712 | NA | CULTIVATED | NOR | 2025 | 4x | assumed | |
| ENV_2025_04_0491 | LÃ¸Lu9317 | NA | CULTIVATED | NOR | 2025 | 4x | assumed | APG43105 |

| code | name | taxon | status | country | batch | ploidy | ploidy_sorce | passportID |
| --- | --- | --- | --- | --- | --- | --- | --- | --- |
| ENV_2025_04_0492 | LÃ¸Lu9216 | NA | CULTIVATED | NOR | 2025 | 4x | assumed | APG84793 |
| ENV_2025_04_0493 | LÃ¸Lu9820 | NA | CULTIVATED | NOR | 2025 | 4x | assumed | APG40115 |
| ENV_2025_04_0494 | LÃ¸Lu9821 | NA | CULTIVATED | NOR | 2025 | 4x | assumed | APG84248 |
| ENV_2025_04_0495 | LÃ¸Lu9822 | NA | CULTIVATED | NOR | 2025 | 4x | assumed | APG32165 |
| ENV_2025_04_0496 | LÃ¸Lu9823 | NA | CULTIVATED | NOR | 2025 | 4x | assumed | APG58577 |
| ENV_2025_04_0513 | I 1270 | sativa | LANDRACE | AFG | 2025 | 4x | assumed | |
| ENV_2025_04_0514 | SA 40163 | falcata | WILD | KAZ | 2025 | 2x | flow cytometry | |
| ENV_2025_04_0517 | SA 38572 | caerulea | WILD | KAZ | 2025 | 2x | assumed | |
| ENV_2025_04_0518 | KEW 850777 | falcata | WILD | ITA | 2025 | 4x | assumed | |
| ENV_2025_04_0519 | VARSAT | sativa | CULTIVATED | ARG | 2025 | 4x | assumed | |
| ENV_2025_04_0520 | SA 38780 | falcata | WILD | KAZ | 2025 | 4x | assumed | |
| ENV_2025_04_0521 | SA 40172 | falcata | WILD | KAZ | 2025 | 2x | flow cytometry | K358-485 |
| ENV_2025_04_0522 | Expedition 218.11 | falcata | WILD | KAZ | 2025 | 4x | assumed | K358-491 |
| ENV_2025_04_0523 | I 2017 | caerulea | WILD | IRN | 2025 | 2x | assumed | K358-555 |
| ENV_2025_04_0524 | KOMETA UKRAINE | sativa | CULTIVATED | RUS | 2025 | 4x | assumed | K358-560 |
| ENV_2025_04_0525 | SA 43136 | caerulea | WILD | KAZ | 2025 | 2x | assumed | K358-562 |
| ENV_2025_04_0526 | I 1457 | sativa | WILD | IRN | 2025 | 4x | assumed | K358-573 |
| ENV_2025_04_0527 | SA 43107 | caerulea | LANDRACE | RUS | 2025 | 2x | assumed | K358-578 |
| ENV_2025_04_0528 | KEW 867261 | varia | WILD | GEO | 2025 | 4x | assumed | K358-591 |
| ENV_2025_04_0529 | KEW 867216 | varia | WILD | GEO | 2025 | 4x | assumed | APG84289-54 |
| ENV_2025_04_0530 | SA 38456 | varia | WILD | KAZ | 2025 | 4x | assumed | APG84289-55 |
| ENV_2025_04_0531 | SA 43084 | caerulea | WILD | KAZ | 2025 | 2x | assumed | APG84289-56 |
| ENV_2025_04_0532 | SA 43034 | varia | WILD | KAZ | 2025 | 2x | flow cytometry | APG84289-57 |
| ENV_2025_04_0533 | I 1464 | sativa | WILD | IRN | 2025 | 4x | assumed | APG84289-58 |
| ENV_2025_04_0534 | IFMI 2341 | sativa | WILD | SAU | 2025 | 4x | assumed | APG84289-59 |
| ENV_2025_04_0535 | KEW 867250 | varia | WILD | GEO | 2025 | 4x | assumed | APG84289-60 |
| ENV_2025_04_0536 | I 736 | varia | WILD | RUS | 2025 | 4x | assumed | APG84289-61 |
| ENV_2025_04_0537 | SEGOVIA | sativa | CULTIVATED | ESP | 2025 | 4x | assumed | APG19014 |
| ENV_2025_04_0538 | SA 42288 | caerulea | WILD | AZE | 2025 | 2x | assumed | APG40163 |
| ENV_2025_04_0539 | SA 35365 | falcata | WILD | KAZ | 2025 | 4x | assumed | APG43006 |
| ENV_2025_04_0540 | GRIMM | sativa | CULTIVATED | USA | 2025 | 4x | assumed | APG43138 |
| ENV_2025_04_0541 | EL KIBAYET | sativa | CULTIVATED | TUN | 2025 | 4x | assumed | APG38572 |
| ENV_2025_04_0542 | TASHKENTSKAJA 3192 | sativa | CULTIVATED | UZB | 2025 | 4x | assumed | APG84094 |
| ENV_2025_04_0543 | KOKORAI | sativa | CULTIVATED | KAZ | 2025 | 4x | assumed | APG7033 |
| ENV_2025_04_0544 | POBIBLEND MANFREDI | sativa | CULTIVATED | ARG | 2025 | 4x | assumed | APG38780 |

| code | name | taxon | status | country | batch | ploidy | ploidy_sorce | passportID |
|---|---|---|---|---|---|---|---|---|
| ENV_2025_04_0545 | I-225-78 | sativa | WILD | EGY | 2025 | 4x | assumed | APG40172 |
| ENV_2025_04_0546 | SA 32114 | sativa | WILD | PAK | 2025 | 4x | assumed | APG84754 |
| ENV_2025_04_0547 | LUZERNE DU TURKESTAN | sativa | UNCERTAIN | DZA | 2025 | 4x | assumed | APG35058 |
| ENV_2025_04_0548 | No.1 | varia | WILD | TUR | 2025 | 4x | assumed | APG35364 |
| ENV_2025_04_0549 | ZHONGCAO NO.3 | sativa | CULTIVATED | CHN | 2025 | 4x | assumed | APG43136 |
| ENV_2025_04_0550 | CPI 32069 | sativa | LANDRACE | CHL | 2025 | 4x | assumed | APG16451 |
| ENV_2025_04_0551 | 1-247-78 | sativa | WILD | EGY | 2025 | 4x | assumed | APG43107 |
| ENV_2025_04_0552 | ICA | sativa | CULTIVATED | PER | 2025 | 4x | assumed | APG84241 |
| ENV_2025_04_0553 | RANCAP | sativa | CULTIVATED | PER | 2025 | 4x | assumed | APG84236 |
| ENV_2025_04_0554 | SA 42143 | sativa | LANDRACE | AZE | 2025 | 4x | assumed | APG38456 |
| ENV_2025_04_0555 | AK 13 | sativa | WILD | CHL | 2025 | 4x | assumed | APG43084 |
| ENV_2025_04_0556 | QASSIM | sativa | CULTIVATED | SAU | 2025 | 4x | assumed | APG43034 |
| ENV_2025_04_0557 | AGUA SALADA | sativa | LANDRACE | PER | 2025 | 4x | assumed | APG16458 |
| ENV_2025_04_0558 | I 738 | falcata | WILD | RUS | 2025 | 4x | assumed | APG38297 |
| ENV_2025_04_0559 | ZHONGCAO NO.3 | sativa | CULTIVATED | CHN | 2025 | 4x | assumed | APG84240 |
| ENV_2025_04_0561 | TASKENTSKAJA 1 | sativa | CULTIVATED | UZB | 2025 | 4x | assumed | APG6605 |
| ENV_2025_04_0562 | LÃ¸Lu8714 | NA | CULTIVATED | NOR | 2025 | 4x | assumed | APG42288 |
| ENV_2025_04_0563 | SA 43105 | caerulea | WILD | RUS | 2025 | 2x | assumed | APG35365 |
| ENV_2025_04_0564 | Expedition 281.03 | varia | WILD | KAZ | 2025 | 4x | assumed | APG8513 |
| ENV_2025_04_0565 | SA 40115 | varia | WILD | KAZ | 2025 | 2x | flow cytometry | APG7071 |
| ENV_2025_04_0567 | I1854 | varia | WILD | NA | 2025 | 4x | assumed | APG84285 |
| ENV_2025_04_0568 | QINGSHUI | varia | CULTIVATED | CHN | 2025 | 4x | assumed | APG7088 |
| ENV_2025_04_0569 | PI 641518 | varia | WILD | MNG | 2025 | 4x | assumed | APG35764 |
| ENV_2025_04_0570 | SARDI 7 SERIES 2 | sativa | CULTIVATED | AUS | 2025 | 4x | assumed | APG32114 |
| ENV_2025_04_0572 | NA | NA | UNCERTAIN | NA | 2025 | 4x | assumed | APG32548 |
| ENV_2025_04_0573 | NA | NA | UNCERTAIN | NA | 2025 | 4x | assumed | APG84289 |
| ENV_2025_04_0574 | NA | NA | UNCERTAIN | NA | 2025 | 4x | assumed | APG6445 |
| ENV_2025_04_0575 | NA | NA | UNCERTAIN | NA | 2025 | 4x | assumed | APG35146 |
| ENV_2025_04_0577 | HYPATI | sativa | CULTIVATED | GRC | 2025 | 4x | assumed | APG6879 |
| ENV_2025_04_0578 | CAOYUAN NO 2 | sativa | CULTIVATED | MNG | 2025 | 4x | assumed | APG37494 |
| ENV_2025_04_0579 | 10955 | sativa | WILD | IND | 2025 | 4x | assumed | APG35761 |
| ENV_2025_04_0580 | 25 | sativa | WILD | IND | 2025 | 4x | assumed | APG35763 |
| ENV_2025_04_0581 | JIAMUSI | sativa | CULTIVATED | CHN | 2025 | 4x | assumed | APG37491 |
| ENV_2025_04_0582 | WALKABOUT | falcata | CULTIVATED | AUS | 2025 | 4x | assumed | APG39314 |
| ENV_2025_04_0583 | CTA004 | sativa | CULTIVATED | AUS | 2025 | 4x | assumed | APG84292 |

| code | name | taxon | status | country | batch | ploidy | ploidy_sorce | passportID |
|---|---|---|---|---|---|---|---|---|
| ENV_2025_04_0584 | VARSAT | sativa | CULTIVATED | ARG | 2025 | 4x | assumed | APG7033 |
| ENV_2025_04_0590 | CTA004 | sativa | CULTIVATED | AUS | 2025 | 4x | assumed | APG84292 |
| ENV_2025_04_0591 | CTA005 | sativa | CULTIVATED | AUS | 2025 | 4x | assumed | APG84293 |
| ENV_2025_04_0592 | CTA006 | varia | CULTIVATED | AUS | 2025 | 4x | assumed | APG84294 |
| ENV_2025_04_0593 | SA 42148 | caerulea | WILD | AZE | 2025 | 2x | assumed | APG42148 |
| ENV_2025_04_0594 | ALP 1.3 | sativa | CULTIVATED | AZE | 2025 | 4x | assumed | APG84852 |
| ENV_2025_04_0595 | SA 38688 | falcata | WILD | KAZ | 2025 | 4x | assumed | APG38688 |
| ENV_2025_04_0596 | SA 42386 | caerulea | WILD | AZE | 2025 | 2x | assumed | APG42386 |
| ENV_2025_04_0597 | CPI 56612 | varia | WILD | RUS | 2025 | 4x | assumed | APG6014 |
| ENV_2025_04_0598 | SA 40117 | varia | WILD | KAZ | 2025 | 2x | flow cytometry | APG40117 |
| ENV_2025_04_0599 | SA 40173 | falcata | WILD | KAZ | 2025 | 4x | assumed | APG40173 |
| ENV_2025_04_0600 | CPI 47194 | caerulea | WILD | RUS | 2025 | 2x | assumed | APG6535 |
| ENV_2025_04_0601 | SA 42357 | varia | WILD | AZE | 2025 | 4x | assumed | APG42357 |
| ENV_2025_04_0602 | I 1862 | varia | WILD | LBN | 2025 | 4x | assumed | APG12973 |
| ENV_2025_04_0603 | MAJMAH | sativa | CULTIVATED | SAU | 2025 | 4x | assumed | APG35206 |
| ENV_2025_04_0604 | SA 43011 | varia | WILD | TUR | 2025 | 4x | assumed | APG43011 |
| ENV_2025_04_0605 | SA 40160 | varia | WILD | KAZ | 2025 | 4x | assumed | APG40160 |
| ENV_2025_04_0606 | SA 42271 | sativa | WILD | AZE | 2025 | 4x | assumed | APG42271 |
| ENV_2025_04_0607 | AFRICAN 135 | sativa | LANDRACE | ISR | 2025 | 4x | assumed | APG6265 |
| ENV_2025_04_0608 | CPI 69356 | sativa | WILD | AZE | 2025 | 4x | assumed | APG10081 |
| ENV_2025_04_0609 | CPI 68513 | sativa | WILD | KGZ | 2025 | 4x | assumed | APG10157 |
| ENV_2025_04_0610 | KETTENA | sativa | CULTIVATED | TUN | 2025 | 4x | assumed | APG7081 |
| ENV_2025_04_0611 | SCONTAMBURLI | sativa | CULTIVATED | ARG | 2025 | 4x | assumed | APG7087 |
| ENV_2025_04_0612 | 228.FAO.51.915 | sativa | WILD | PAK | 2025 | 4x | assumed | APG44993 |
| ENV_2025_04_0613 | IFMI 1849 | sativa | WILD | AFG | 2025 | 4x | assumed | APG38226 |
| ENV_2025_04_0614 | SA 42178 | sativa | LANDRACE | AZE | 2025 | 4x | assumed | APG42178 |
| ENV_2025_04_0615 | AI 2045 | sativa | CULTIVATED | JPN | 2025 | 4x | assumed | APG44984 |
| ENV_2025_04_0616 | BOINICA | sativa | CULTIVATED | BGR | 2025 | 4x | assumed | APG37601 |
| ENV_2025_04_0617 | SA 32113 | sativa | WILD | PER | 2025 | 4x | assumed | APG32113 |
| ENV_2025_04_0618 | SHATILOSKAYA | sativa | UNCERTAIN | RUS | 2025 | 4x | assumed | APG6945 |
| ENV_2025_04_0619 | KOKBALAUSA | sativa | CULTIVATED | KAZ | 2025 | 4x | assumed | APG84284 |
| ENV_2025_04_0620 | KRASNOKUTSKAYA 4009 | varia | UNCERTAIN | RUS | 2025 | 4x | assumed | APG7007 |
| ENV_2025_04_0621 | I 1288 | sativa | WILD | USA | 2025 | 4x | assumed | APG19032 |
| ENV_2025_04_0622 | SA 32547 | varia | WILD | MAR | 2025 | 4x | assumed | APG32547 |
| ENV_2025_04_0624 | CPI 56663 | varia | WILD | CHN | 2025 | 4x | assumed | APG6065 |

| code | name | taxon | status | country | batch | ploidy | ploidy_sorce | passportID |
|---|---|---|---|---|---|---|---|---|
| ENV_2025_04_0641 | DIKORASTUSCAJA | falcata | CULTIVATED | KAZ | 2025 | 4x | assumed | APG40176 |
| ENV_2025_04_0642 | SA 37618 | caerulea | WILD | TUR | 2025 | 2x | assumed | APG37618 |
| ENV_2025_04_0643 | SEMIRECENSKAJA | sativa | UNCERTAIN | RUS | 2025 | 4x | assumed | APG8308 |
| ENV_2025_04_0644 | SA 38531 | varia | WILD | KAZ | 2025 | 4x | assumed | APG38531 |
| ENV_2025_04_0645 | SA 42371 | varia | WILD | AZE | 2025 | 4x | assumed | APG42371 |
| ENV_2025_04_0646 | SA 38869 | falcata | WILD | KAZ | 2025 | 4x | assumed | APG38869 |
| ENV_2025_04_0647 | CPI 56624 | falcata | WILD | RUS | 2025 | 4x | assumed | APG6026 |
| ENV_2025_04_0648 | KEW 867227 | varia | WILD | GEO | 2025 | 4x | assumed | APG84237 |
| ENV_2025_04_0649 | ROMAGNOLA | sativa | UNCERTAIN | ITA | 2025 | 4x | assumed | APG6651 |
| ENV_2025_04_0650 | Expedition 325.03 | varia | WILD | KAZ | 2025 | 4x | assumed | APG84799 |
| ENV_2025_04_0651 | SA 37608 | caerulea | WILD | IRN | 2025 | 2x | assumed | APG37608 |
| ENV_2025_04_0652 | SA 38771 | falcata | WILD | KAZ | 2025 | 4x | assumed | APG38771 |
| ENV_2025_04_0654 | SA 44105 | varia | WILD | CHN | 2025 | 4x | assumed | APG44105 |
| ENV_2025_04_0655 | CPI 125492 | falcata | WILD | RUS | 2025 | 4x | assumed | APG32093 |
| ENV_2025_04_0656 | PREMARIACCO | sativa | UNCERTAIN | ITA | 2025 | 4x | assumed | APG7058 |
| ENV_2025_04_0657 | SA 38862 | falcata | WILD | KAZ | 2025 | 4x | assumed | APG38862 |
| ENV_2025_04_0658 | CPI 25860 | sativa | WILD | CHL | 2025 | 4x | assumed | APG6370 |
| ENV_2025_04_0659 | NORSEMAN | sativa | CULTIVATED | USA | 2025 | 4x | assumed | APG35216 |
| ENV_2025_04_0660 | CPI 71957 | sativa | WILD | IRN | 2025 | 4x | assumed | APG10141 |
| ENV_2025_04_0663 | BORDENAVE | sativa | CULTIVATED | ARG | 2025 | 4x | assumed | APG7028 |
| ENV_2025_04_0664 | SA 32087 | sativa | WILD | CHN | 2025 | 4x | assumed | APG32087 |
| ENV_2025_04_0665 | GANNONG NO. 6 | varia | CULTIVATED | CHN | 2025 | 4x | assumed | APG58575 |
| ENV_2025_04_0666 | I 1472 | sativa | WILD | TUR | 2025 | 4x | assumed | APG16466 |
| ENV_2025_04_0667 | SA 32101 | varia | WILD | CHN | 2025 | 4x | assumed | APG32101 |
| ENV_2025_04_0668 | SAN JOSE | sativa | CULTIVATED | PER | 2025 | 4x | assumed | APG35193 |
| ENV_2025_04_0669 | SALADA GRANDE | sativa | CULTIVATED | PER | 2025 | 4x | assumed | APG35164 |
| ENV_2025_04_0670 | AOUINET | sativa | UNCERTAIN | TUN | 2025 | 4x | assumed | APG7084 |
| ENV_2025_04_0671 | GAFSA | sativa | UNCERTAIN | TUN | 2025 | 4x | assumed | APG7069 |
| ENV_2025_04_0672 | OSIMTAL | sativa | CULTIVATED | KAZ | 2025 | 4x | assumed | APG84286 |
| ENV_2025_04_0673 | SA 32111 | sativa | WILD | MAR | 2025 | 4x | assumed | APG32111 |
| ENV_2025_04_0674 | SA 43055 | sativa | WILD | BGR | 2025 | 4x | assumed | APG43055 |
| ENV_2025_04_0675 | TISZANAGYFALUI | varia | UNCERTAIN | HUN | 2025 | 4x | assumed | APG6608 |
| ENV_2025_04_0676 | CPI 55554 | sativa | WILD | EGY | 2025 | 4x | assumed | APG7026 |
| ENV_2025_04_0677 | SA 45675 | sativa | CULTIVATED | BOL | 2025 | 4x | assumed | APG45675 |
| ENV_2025_04_0678 | CPI 125496 | varia | WILD | GEO | 2025 | 4x | assumed | APG28489 |

| code | name | taxon | status | country | batch | ploidy | ploidy_sorce | passportID |
|---|---|---|---|---|---|---|---|---|
| ENV_2025_04_0679 | IFMI 2346 | sativa | WILD | PAK | 2025 | 4x | assumed | APG38300 |
| ENV_2025_04_0680 | CTA043 | varia | CULTIVATED | AUS | 2025 | 4x | assumed | APG85032 |
| ENV_2025_04_0681 | GANNONG NO 1 | varia | CULTIVATED | CHN | 2025 | 4x | assumed | APG37516 |
| ENV_2025_04_0682 | VAHSHSKAYA 233 | sativa | CULTIVATED | UZB | 2025 | 4x | assumed | APG44996 |
| ENV_2025_04_0683 | I 926 | sativa | WILD | ITA | 2025 | 4x | assumed | APG7059 |
| ENV_2025_04_0684 | SA 42121 | sativa | LANDRACE | AZE | 2025 | 4x | assumed | APG42121 |
| ENV_2025_04_0685 | ITALIAN LUCERNE GEOD | sativa | UNCERTAIN | AUS | 2025 | 4x | assumed | APG3932 |
| ENV_2025_04_0686 | 2010 | caerulea | WILD | TUR | 2025 | 2x | assumed | APG37621 |
| ENV_2025_04_0687 | CTA008 | sativa | CULTIVATED | NA | 2025 | 4x | assumed | APG85044 |
| ENV_2025_04_0688 | G 1306 | sativa | LANDRACE | AFG | 2025 | 4x | assumed | APG45670 |
| ENV_2025_04_0689 | CPI 53030 | sativa | WILD | SAU | 2025 | 4x | assumed | APG6742 |
| ENV_2025_04_0691 | KOMETA UKRAINE | sativa | CULTIVATED | RUS | 2025 | 4x | assumed | APG35364 |
| ENV_2025_04_0692 | SA 36133 | falcata | WILD | GRC | 2025 | 4x | assumed | APG36133 |
| ENV_2025_04_0693 | IFMI 2081 | sativa | WILD | IRQ | 2025 | 4x | assumed | APG38231 |
| ENV_2025_04_0694 | IFMI 2362 | sativa | WILD | SYR | 2025 | 4x | assumed | APG38309 |
| ENV_2025_04_0695 | PERUVIANSKAYA | sativa | CULTIVATED | PER | 2025 | 4x | assumed | APG6432 |
| ENV_2025_04_0696 | SCONTAMBURLI | sativa | CULTIVATED | ARG | 2025 | 4x | assumed | APG7087 |
| ENV_2025_04_0697 | SA 42132 | caerulea | WILD | AZE | 2025 | 2x | assumed | APG42132 |
| ENV_2025_04_0698 | SA 40170 | falcata | WILD | KAZ | 2025 | 4x | flow cytometry | APG40170 |
| ENV_2025_04_0699 | SA 42376 | caerulea | WILD | AZE | 2025 | 2x | assumed | APG42376 |
| ENV_2025_04_0700 | VIR 50717 | varia | WILD | KAZ | 2025 | 4x | assumed | APG84275 |
| ENV_2025_04_0702 | Expedition 113.11 | falcata | WILD | KAZ | 2025 | 4x | assumed | APG84742 |
| ENV_2025_04_0703 | SA 42124 | caerulea | WILD | AZE | 2025 | 2x | assumed | APG42124 |
| ENV_2025_04_0704 | SA 38716 | falcata | WILD | KAZ | 2025 | 4x | assumed | APG38716 |
| ENV_2025_04_0705 | PI 631676 | falcata | WILD | MNG | 2025 | 4x | assumed | APG85089 |
| ENV_2025_04_0706 | PI 631677 | falcata | WILD | MNG | 2025 | 4x | assumed | APG85090 |
| ENV_2025_04_0707 | PI 631679 | falcata | WILD | MNG | 2025 | 4x | assumed | APG85091 |
| ENV_2025_04_0708 | W6 39982 | falcata | WILD | RUS | 2025 | 4x | assumed | APG85093 |
| ENV_2025_04_0709 | PI 145202 | sativa | WILD | SAU | 2025 | 4x | assumed | APG85094 |
| ENV_2025_04_0710 | PI 251692 | sativa | WILD | RUS | 2025 | 4x | assumed | APG85095 |
| ENV_2025_04_0711 | PI 380916 | sativa | WILD | IRN | 2025 | 4x | assumed | APG85096 |
| ENV_2025_04_0712 | PI 452469 | sativa | WILD | CAN | 2025 | 4x | assumed | APG85097 |
| ENV_2025_04_0713 | CPI 125491 | sativa | WILD | RUS | 2025 | 4x | assumed | APG32092 |
| ENV_2025_04_0714 | 1208 | varia | LANDRACE | RUS | 2025 | 4x | assumed | APG84260 |
| ENV_2025_04_0715 | MELUTINSKY TASHKENTSKY 1 | sativa | CULTIVATED | RUS | 2025 | 4x | assumed | APG32089 |

| code | name | taxon | status | country | batch | ploidy | ploidy_sorce | passportID |
|---|---|---|---|---|---|---|---|---|
| ENV_2025_04_0716 | TASKENTSKAJA | sativa | CULTIVATED | UZB | 2025 | 4x | assumed | APG45000 |
| ENV_2025_04_0717 | LACHAKA | sativa | CULTIVATED | IND | 2025 | 4x | assumed | APG45680 |
| ENV_2025_04_0718 | CPI 56623 | varia | WILD | RUS | 2025 | 4x | assumed | APG6025 |
| ENV_2025_04_0719 | VIR 24829 | falcata | WILD | RUS | 2025 | 4x | assumed | APG84269 |
| ENV_2025_04_0720 | CPI 56621 | falcata | WILD | RUS | 2025 | 4x | assumed | APG6023 |
| ENV_2025_04_0721 | SALADINA | sativa | CULTIVATED | KEN | 2025 | 4x | assumed | APG37602 |
| ENV_2025_04_0722 | LANGHE | sativa | UNCERTAIN | ITA | 2025 | 4x | assumed | APG7060 |
| ENV_2025_04_0723 | I 1468 | sativa | WILD | IRN | 2025 | 4x | assumed | APG16462 |
| ENV_2025_04_0724 | M2-15 | varia | UNCERTAIN | BGR | 2025 | 4x | assumed | APG6376 |
| ENV_2025_04_0725 | SA 32062 | sativa | WILD | YEM | 2025 | 4x | assumed | APG32062 |
| ENV_2025_04_0726 | 51087 | sativa | WILD | CHN | 2025 | 4x | assumed | APG32088 |
| ENV_2025_04_0727 | POLTAVSKAJA 256 | sativa | UNCERTAIN | RUS | 2025 | 4x | assumed | APG8301 |
| ENV_2025_04_0728 | BL 422 | sativa | CULTIVATED | SRB | 2025 | 4x | assumed | APG44983 |
| ENV_2025_04_0746 | SA 32108 | varia | WILD | ROU | 2025 | 4x | assumed | APG32108 |
| ENV_2025_04_0747 | KEW 867375 | varia | WILD | GEO | 2025 | 4x | assumed | APG84251 |
| ENV_2025_04_0748 | BOU CHEMMA | sativa | UNCERTAIN | TUN | 2025 | 4x | assumed | APG7082 |
| ENV_2025_04_0749 | YI-1 | sativa | CULTIVATED | ESP | 2025 | 4x | assumed | APG6567 |
| ENV_2025_04_0750 | SA 38948 | falcata | WILD | KAZ | 2025 | 4x | assumed | APG38948 |
| ENV_2025_04_0751 | SA 38973 | falcata | WILD | KAZ | 2025 | 4x | assumed | APG38973 |
| ENV_2025_04_0752 | SA 43083 | caerulea | WILD | KAZ | 2025 | 2x | assumed | APG43083 |
| ENV_2025_04_0753 | IFMI 2340 | sativa | WILD | SAU | 2025 | 4x | assumed | APG38296 |
| ENV_2025_04_0754 | I-278-78 | sativa | WILD | BHR | 2025 | 4x | assumed | APG35765 |
| ENV_2025_04_0755 | MIELGA NO 1 | sativa | CULTIVATED | ESP | 2025 | 4x | assumed | APG6566 |
| ENV_2025_04_0756 | VERTUS | sativa | CULTIVATED | SWE | 2025 | 4x | assumed | APG8876 |
| ENV_2025_04_0758 | CPI 121622 | sativa | LANDRACE | DZA | 2025 | 4x | assumed | APG32086 |
| ENV_2025_04_0760 | CPI 50123 | sativa | WILD | RUS | 2025 | 4x | assumed | APG32119 |
| ENV_2025_04_0761 | DINGXI | sativa | CULTIVATED | CHN | 2025 | 4x | assumed | APG37497 |
| ENV_2025_04_0762 | SEFTINI R69 | sativa | UNCERTAIN | TUN | 2025 | 4x | assumed | APG7083 |
| ENV_2025_04_0763 | SA 38615 | sativa | WILD | KAZ | 2025 | 4x | assumed | APG38615 |
| ENV_2025_04_0764 | GANNONG NO. 5 | varia | CULTIVATED | CHN | 2025 | 4x | assumed | APG58574 |
| ENV_2025_04_0765 | FORTIN PERGAMINO | sativa | CULTIVATED | ARG | 2025 | 4x | assumed | APG7029 |
| ENV_2025_04_0766 | IFMI 2208 | sativa | WILD | SDN | 2025 | 4x | assumed | APG38269 |
| ENV_2025_04_0767 | PALAVA | sativa | CULTIVATED | CZE | 2025 | 4x | assumed | APG32543 |
| ENV_2025_04_0768 | CPI 57930 | sativa | WILD | IND | 2025 | 4x | assumed | APG7339 |
| ENV_2025_04_0769 | SA 43145 | sativa | WILD | IRN | 2025 | 4x | assumed | APG10127 |

| code | name | taxon | status | country | batch | ploidy | ploidy_sorce | passportID |
|---|---|---|---|---|---|---|---|---|
| ENV_2025_04_0770 | VIR 50713 | varia | WILD | KAZ | 2025 | 4x | assumed | APG19024 |
| ENV_2025_04_0771 | Expedition 202.07 | caerulea | WILD | KAZ | 2025 | 2x | assumed | APG6058 |
| ENV_2025_04_0772 | KEW 959603 | sativa | WILD | PAK | 2025 | 4x | assumed | APG7067 |
| ENV_2025_04_0773 | PI 631584 | falcata | WILD | ITA | 2025 | 4x | assumed | APG6716 |
| ENV_2025_04_0774 | PI 631605 | falcata | WILD | NPL | 2025 | 4x | assumed | APG37905 |
| ENV_2025_04_0775 | PI 631611 | falcata | WILD | NPL | 2025 | 4x | assumed | APG34826 |
| ENV_2025_04_0776 | PI 631612 | falcata | WILD | NPL | 2025 | 4x | assumed | APG37504 |
| ENV_2025_04_0777 | SA 42389 | caerulea | WILD | AZE | 2025 | 2x | assumed | APG37519 |
| ENV_2025_04_0778 | Expedition 47.05 | varia | WILD | KAZ | 2025 | 4x | assumed | APG10070 |
| ENV_2025_04_0779 | SA 40177 | varia | WILD | KAZ | 2025 | 4x | assumed | APG45671 |
| ENV_2025_04_0780 | SA 40116 | caerulea | WILD | KAZ | 2025 | 2x | assumed | APG18334 |
| ENV_2025_04_0781 | KEW 867283 | varia | WILD | GEO | 2025 | 4x | assumed | APG44988 |
| ENV_2025_04_0782 | SA 40146 | varia | WILD | KAZ | 2025 | 2x | flow cytometry | APG38257 |
| ENV_2025_04_0783 | SA 40141 | caerulea | WILD | KAZ | 2025 | 2x | assumed | APG611 |
| ENV_2025_04_0785 | G 11313 | caerulea | UNCERTAIN | TUR | 2025 | 2x | assumed | APG7073 |
| ENV_2025_04_0786 | SA 42253 | caerulea | WILD | AZE | 2025 | 2x | assumed | APG84089 |
| ENV_2025_04_0787 | SA 42196 | caerulea | WILD | AZE | 2025 | 2x | assumed | APG85033 |
| ENV_2025_04_0788 | SA 40154 | varia | WILD | KAZ | 2025 | 4x | flow cytometry | APG10125 |
| ENV_2025_04_0789 | SA 42530 | caerulea | WILD | AZE | 2025 | 2x | assumed | APG7065 |
| ENV_2025_04_0791 | SA 43108 | caerulea | LANDRACE | GEO | 2025 | 2x | assumed | APG84825 |
| ENV_2025_04_0792 | Expedition 12.09 | falcata | WILD | KAZ | 2025 | 4x | assumed | APG85031 |
| ENV_2025_04_0793 | PI 452470 | sativa | WILD | CAN | 2025 | 4x | assumed | APG43145 |
| ENV_2025_04_0794 | PI 516840 | sativa | WILD | MAR | 2025 | 4x | assumed | APG84274 |
| ENV_2025_04_0795 | PI 516841 | sativa | WILD | MAR | 2025 | 4x | assumed | APG84837 |
| ENV_2025_04_0796 | PI 632066 | sativa | WILD | PAK | 2025 | 4x | assumed | APG84976 |
| ENV_2025_04_0797 | W6 23584 | sativa | WILD | CHN | 2025 | 4x | assumed | APG85085 |
| ENV_2025_04_0798 | W6 40005 | sativa | WILD | RUS | 2025 | 4x | assumed | APG85086 |
| ENV_2025_04_0799 | ABY-Af 1430 | falcata | WILD | RUS | 2025 | 4x | assumed | APG85087 |
| ENV_2025_04_0800 | PI 631950 | varia | WILD | CHN | 2025 | 4x | assumed | APG85088 |
| ENV_2025_04_0801 | I 1865 | sativa | WILD | GRC | 2025 | 4x | assumed | APG42389 |
| ENV_2025_04_0802 | SHAQRA | sativa | CULTIVATED | SAU | 2025 | 4x | assumed | APG84812 |
| ENV_2025_04_0803 | GR 605 | sativa | WILD | MAR | 2025 | 4x | assumed | APG40177 |
| ENV_2025_04_0804 | CPI 50178 | varia | WILD | ESP | 2025 | 4x | assumed | APG40116 |
| ENV_2025_04_0805 | MARUSINSKAJA 81 | sativa | UNCERTAIN | RUS | 2025 | 4x | assumed | APG84243 |
| ENV_2025_04_0806 | SA 38850 | varia | WILD | KAZ | 2025 | 4x | assumed | APG40146 |

| code | name | taxon | status | country | batch | ploidy | ploidy_sorce | passportID |
|---|---|---|---|---|---|---|---|---|
| ENV_2025_04_0807 | KAPCHAGAISKAYA 80 | sativa | LANDRACE | KAZ | 2025 | 4x | assumed | APG40141 |
| ENV_2025_04_0808 | WEINAN | sativa | UNCERTAIN | CHN | 2025 | 4x | assumed | APG84247 |
| ENV_2025_04_0825 | SA 43622 | falcata | WILD | RUS | 2025 | 4x | assumed | APG12979 |
| ENV_2025_04_0827 | KEW 809328 | falcata | WILD | LBN | 2025 | 4x | assumed | APG35157 |
| ENV_2025_04_0828 | SA 38816 | varia | WILD | KAZ | 2025 | 4x | assumed | APG6591 |
| ENV_2025_04_0829 | SA 40128 | varia | WILD | KAZ | 2025 | 4x | assumed | APG7016 |
| ENV_2025_04_0830 | CPI 103210 | varia | WILD | LBY | 2025 | 4x | assumed | APG38850 |
| ENV_2025_04_0831 | MONSEFU | sativa | CULTIVATED | PER | 2025 | 4x | assumed | APG84283 |
| ENV_2025_04_0832 | CPI 53030 | sativa | WILD | SAU | 2025 | 4x | assumed | APG36736 |
| ENV_2025_04_0833 | LADAK | sativa | CULTIVATED | CAN | 2025 | 4x | assumed | K358-666 |
| ENV_2025_04_0834 | VIR 6128 | sativa | WILD | RUS | 2025 | 4x | assumed | K358-669 |
| ENV_2025_04_0835 | CPI 103035 | varia | WILD | LBY | 2025 | 4x | assumed | K358-670 |
| ENV_2025_04_0836 | I 2016 | sativa | WILD | IRN | 2025 | 4x | assumed | K358-673 |
| ENV_2025_04_0837 | SA 43088 | caerulea | WILD | TUR | 2025 | 2x | assumed | K358-683 |
| ENV_2025_04_0838 | SA 38999 | sativa | WILD | KAZ | 2025 | 4x | assumed | K358-688 |
| ENV_2025_04_0839 | SARDI GRAZER | sativa | CULTIVATED | AUS | 2025 | 4x | assumed | K358-689 |
| ENV_2025_04_0841 | CPI 71943 | sativa | CULTIVATED | IRN | 2025 | 4x | assumed | APG84289-78 |
| ENV_2025_04_0842 | COIMBATORE | sativa | CULTIVATED | IND | 2025 | 4x | assumed | APG84289-79 |
| ENV_2025_04_0843 | SLAVIANSKAJA MESTINAJA (LOCAL) | sativa | UNCERTAIN | RUS | 2025 | 4x | assumed | APG84289-80 |
| ENV_2025_04_0844 | POLESANA | sativa | CULTIVATED | ITA | 2025 | 4x | assumed | APG84289-81 |
| ENV_2025_04_0845 | ARGENTINSKAYA | sativa | CULTIVATED | ARG | 2025 | 4x | assumed | APG84289-82 |
| ENV_2025_04_0846 | PA26 | sativa | WILD | TUR | 2025 | 4x | assumed | APG84289-83 |
| ENV_2025_04_0847 | HASAWI | sativa | CULTIVATED | SAU | 2025 | 4x | assumed | APG84289-84 |
| ENV_2025_04_0848 | HUMENG | sativa | CULTIVATED | CHN | 2025 | 4x | assumed | APG84289-85 |
| ENV_2025_04_0849 | AOHAN | sativa | CULTIVATED | CHN | 2025 | 4x | assumed | APG43622 |
| ENV_2025_04_0850 | GRUSIA | sativa | CULTIVATED | RUS | 2025 | 4x | assumed | APG84091 |
| ENV_2025_04_0851 | PAMPA | sativa | CULTIVATED | ARG | 2025 | 4x | assumed | APG851 |
| ENV_2025_04_0852 | CPI 36084 | sativa | WILD | RUS | 2025 | 4x | assumed | APG38816 |
| ENV_2025_04_0853 | SAN MARTIN FAV | sativa | CULTIVATED | ARG | 2025 | 4x | assumed | APG40128 |
| ENV_2025_04_0854 | IFMI 2177 | sativa | WILD | SYR | 2025 | 4x | assumed | APG21580 |
| ENV_2025_04_0855 | AFRICAN | sativa | CULTIVATED | EGY | 2025 | 4x | assumed | APG44982 |
| ENV_2025_04_0856 | TURKISH LUCERNE | sativa | UNCERTAIN | TUR | 2025 | 4x | assumed | APG6742 |
| ENV_2025_04_0857 | TAGUIURA R71 | sativa | UNCERTAIN | TUN | 2025 | 4x | assumed | APG6863 |
| ENV_2025_04_0859 | CTA044 | varia | CULTIVATED | AUS | 2025 | 4x | assumed | APG21417 |
| ENV_2025_04_0860 | CPI 71941 | varia | WILD | IRN | 2025 | 4x | assumed | APG35057 |

| code | name | taxon | status | country | batch | ploidy | ploidy_sorce | passportID |
|---|---|---|---|---|---|---|---|---|
| ENV_2025_04_0861 | SAN PASTORE | sativa | CULTIVATED | ITA | 2025 | 4x | assumed | APG43088 |
| ENV_2025_04_0862 | SA 32544 | sativa | LANDRACE | CHN | 2025 | 4x | assumed | APG38999 |
| ENV_2025_04_0863 | Expedition 112.02 | varia | WILD | KAZ | 2025 | 4x | assumed | APG1045 |
| ENV_2025_04_0864 | CTA042 | varia | CULTIVATED | AUS | 2025 | 4x | assumed | APG32546 |
| ENV_2025_06_0001 | Muramatsu Nugata | sativa | CULTIVATED | JPN | 2025 | 4x | assumed | |
| ENV_2025_06_0002 | Uchiura Istukana | sativa | CULTIVATED | JPN | 2025 | 4x | assumed | |
| ENV_2025_06_0003 | Fukuyama | sativa | CULTIVATED | JPN | 2025 | 4x | assumed | |
| ENV_2025_06_0004 | Inoshima | sativa | CULTIVATED | JPN | 2025 | 4x | assumed | |
| ENV_2025_06_0005 | Hopponmatsu | sativa | CULTIVATED | JPN | 2025 | 4x | assumed | |
| ENV_2025_06_0006 | Isa Yamaguchi | sativa | CULTIVATED | JPN | 2025 | 4x | assumed | |
| ENV_2025_06_0007 | Tokusa | sativa | CULTIVATED | JPN | 2025 | 4x | assumed | |
| ENV_2025_06_0008 | Tchiwakaba | sativa | CULTIVATED | JPN | 2025 | 4x | assumed | |
| ENV_2025_06_0009 | NS VRZAC I | sativa | CULTIVATED | SRB | 2025 | 4x | assumed | |
| ENV_2025_06_0010 | Zdravka | sativa | CULTIVATED | HRV | 2025 | 4x | assumed | |
| ENV_2025_06_0011 | Osjeska | sativa | CULTIVATED | SRB | 2025 | 4x | assumed | |
| ENV_2025_06_0012 | Osjecanka | sativa | CULTIVATED | SRB | 2025 | 4x | assumed | |
| ENV_2025_06_0013 | Dravka | sativa | CULTIVATED | SRB | 2025 | 4x | assumed | |
| ENV_2025_06_0014 | NS Banat | sativa | CULTIVATED | SRB | 2025 | 4x | assumed | |
| ENV_2025_06_0015 | Sprinter | sativa | CULTIVATED | ESP | 2025 | 4x | assumed | |
| ENV_2025_06_0016 | Campera | sativa | CULTIVATED | ESP | 2025 | 4x | assumed | |
| ENV_2025_06_0017 | Zdrava | sativa | CULTIVATED | HRV | 2025 | 4x | assumed | |
| ENV_2025_06_0018 | Milda | sativa | CULTIVATED | LTU | 2025 | 4x | assumed | |
| ENV_2025_06_0019 | Antane | sativa | CULTIVATED | LTU | 2025 | 4x | assumed | |
| ENV_2025_06_0020 | Malvina | sativa | CULTIVATED | LTU | 2025 | 4x | assumed | |
| ENV_2025_06_0021 | Birute | sativa | CULTIVATED | LTU | 2025 | 4x | assumed | |
| ENV_2025_06_0022 | Titan 5 | sativa | CULTIVATED | NZL | 2025 | 4x | assumed | |
| ENV_2025_06_0023 | Stamina GT5 | sativa | CULTIVATED | NZL | 2025 | 4x | assumed | |
| ENV_2025_06_0024 | Stamina GT6 | sativa | CULTIVATED | NZL | 2025 | 4x | assumed | |
| ENV_2025_06_0025 | ES076 | sativa | WILD | ESP | 2025 | 4x | assumed | |
| ENV_2025_06_0026 | ES078 | sativa | WILD | ESP | 2025 | 4x | assumed | |
| ENV_2025_06_0027 | ES079 | sativa | WILD | ESP | 2025 | 4x | assumed | |
| ENV_2025_06_0028 | ES081 | sativa | WILD | ESP | 2025 | 4x | assumed | |
| ENV_2025_06_0029 | ES086 | sativa | WILD | ESP | 2025 | 4x | assumed | |
| ENV_2025_06_0030 | ES087 | sativa | WILD | ESP | 2025 | 4x | assumed | |
| ENV_2025_06_0031 | ES089 | sativa | WILD | ESP | 2025 | 4x | assumed | |

| code | name | taxon | status | country | batch | ploidy | ploidy_sorce | passportID |
|---|---|---|---|---|---|---|---|---|
| ENV_2025_06_0032 | ES093 | sativa | WILD | ESP | 2025 | 4x | assumed | |
| ENV_2025_06_0033 | G 8252 | sativa | CULTIVATED | IRN | 2025 | 4x | assumed | PI201864 |
| ENV_2025_06_0034 | Luzerna de Zaragoza | sativa | LANDRACE | ESP | 2025 | 4x | assumed | PI202731 |
| ENV_2025_06_0035 | Sazova Kair | sativa | LANDRACE | TUR | 2025 | 4x | assumed | PI205198 |
| ENV_2025_06_0036 | No. 1226 | sativa | LANDRACE | ZAF | 2025 | 4x | assumed | PI206340 |
| ENV_2025_06_0037 | G 12813 | sativa | WILD | GRC | 2025 | 4x | assumed | PI206572 |
| ENV_2025_06_0038 | G 13599 | sativa | WILD | GRC | 2025 | 4x | assumed | PI206573 |
| ENV_2025_06_0039 | SA 6767 | sativa | WILD | GRC | 2025 | 4x | assumed | PI206574 |
| ENV_2025_06_0040 | G 13600 | sativa | LANDRACE | GRC | 2025 | 4x | assumed | PI206575 |
| ENV_2025_06_0041 | BANKUTI TAJFAITA | sativa | LANDRACE | BGR | 2025 | 4x | assumed | PI259531 |
| ENV_2025_06_0042 | SZARVASI | sativa | LANDRACE | BGR | 2025 | 4x | assumed | PI259533 |
| ENV_2025_06_0043 | No. 972 | sativa | WILD | PAK | 2025 | 4x | assumed | PI269930 |
| ENV_2025_06_0044 | CN 31366 | sativa | WILD | NOR | 2025 | 4x | assumed | PI270315 |
| ENV_2025_06_0045 | APASCO | sativa | WILD | MEX | 2025 | 4x | assumed | PI286353 |
| ENV_2025_06_0046 | Ames 118 | sativa | LANDRACE | ARG | 2025 | 4x | assumed | PI286355 |
| ENV_2025_06_0047 | ESPANOLA | sativa | LANDRACE | ESP | 2025 | 4x | assumed | PI286363 |
| ENV_2025_06_0048 | OAXACA | sativa | LANDRACE | MEX | 2025 | 4x | assumed | PI286369 |
| ENV_2025_06_0049 | IORO | sativa | LANDRACE | PER | 2025 | 4x | assumed | PI355878 |
| ENV_2025_06_0050 | MONSEFU | sativa | LANDRACE | PER | 2025 | 4x | assumed | PI355881 |
| ENV_2025_06_0051 | PALLASCA | sativa | CULTIVATED | PER | 2025 | 4x | assumed | PI355883 |
| ENV_2025_06_0052 | PAMPEANA | sativa | LANDRACE | ARG | 2025 | 4x | assumed | PI364239 |
| ENV_2025_06_0053 | BOINITZA | sativa | CULTIVATED | BGR | 2025 | 4x | assumed | PI371953 |
| ENV_2025_06_0054 | DUNAVKA | sativa | LANDRACE | BGR | 2025 | 4x | assumed | PI371954 |
| ENV_2025_06_0055 | PLEVEN 1 | sativa | LANDRACE | BGR | 2025 | 4x | assumed | PI371955 |
| ENV_2025_06_0056 | CIN 1925 | sativa | CULTIVATED | NOR | 2025 | 4x | assumed | PI381922 |
| ENV_2025_06_0057 | HUNTER RIVER LUCERNE | sativa | CULTIVATED | MEX | 2025 | 4x | assumed | PI451728 |
| ENV_2025_06_0058 | PAINE | sativa | CULTIVATED | ARG | 2025 | 4x | assumed | PI458916 |
| ENV_2025_06_0059 | JE 094 | caerulea | UNCERTAIN | TUR | 2025 | 2x | assumed | PI464714 |
| ENV_2025_06_0060 | JE 105 | caerulea | UNCERTAIN | TUR | 2025 | 2x | assumed | PI464719 |
| ENV_2025_06_0061 | JE 017 | sativa | WILD | TUR | 2025 | 4x | assumed | PI464725 |
| ENV_2025_06_0062 | USAK | sativa | LANDRACE | TUR | 2025 | 4x | assumed | PI464730 |
| ENV_2025_06_0063 | GURON | sativa | WILD | TUR | 2025 | 4x | assumed | PI464739 |
| ENV_2025_06_0064 | JE 038 | sativa | CULTIVATED | TUR | 2025 | 4x | assumed | PI464750 |
| ENV_2025_06_0065 | Musette | sativa | CULTIVATED | FRA | 2025 | 4x | assumed | |
| ENV_2025_06_0066 | Linsey | sativa | CULTIVATED | FRA | 2025 | 4x | assumed | |

| code | name | taxon | status | country | batch | ploidy | ploidy_sorce | passportID |
|---|---|---|---|---|---|---|---|---|
| ENV_2025_06_0067 | L2676 | sativa | CULTIVATED | FRA | 2025 | 4x | assumed | |
| ENV_2025_06_0068 | Sativor | sativa | CULTIVATED | FRA | 2025 | 4x | assumed | |
| ENV_2025_06_0069 | L0462 | sativa | CULTIVATED | FRA | 2025 | 4x | assumed | |
| ENV_2025_06_0070 | r2n_luz_2024_3 | sativa | CULTIVATED | FRA | 2025 | 4x | assumed | |
| ENV_2025_06_0071 | Manitou | sativa | CULTIVATED | CAN | 2025 | 4x | assumed | |
| ENV_2025_06_0072 | NS Azra | sativa | CULTIVATED | SRB | 2025 | 4x | assumed | |
| EUC_MS_0005 | Galaxy | sativa | CULTIVATED | FRA | 2022 | 4x | assumed | |
| EUC_MS_0006 | MILKY MAX | sativa | CULTIVATED | FRA | 2022 | 4x | assumed | |
| EUC_MS_0008 | SW Nexus | sativa | CULTIVATED | SWE | 2022 | 4x | assumed | |
| EUC_MS_001 | Sanditi | sativa | CULTIVATED | FRA | 2022 | 4x | assumed | |
| EUC_MS_0013 | K-22 | sativa | CULTIVATED | SRB | 2022 | 4x | assumed | |
| EUC_MS_0015 | Nigara | sativa | CULTIVATED | SRB | 2022 | 4x | assumed | |
| EUC_MS_002 | Mezzo | sativa | CULTIVATED | FRA | 2022 | 4x | assumed | |
| EUC_MS_003 | Dorine | sativa | CULTIVATED | FRA | 2022 | 4x | assumed | |
| EUC_MS_004 | BANAT VS | sativa | CULTIVATED | SRB | 2022 | 4x | assumed | |
| EUC_MS_0055 | Barallix | sativa | CULTIVATED | FRA | 2022 | 4x | assumed | |
| EUC_MS_0056 | Aveyron2011 | sativa | LANDRACE | FRA | 2022 | 4x | assumed | |
| EUC_MS_0057 | Barlydia | sativa | CULTIVATED | FRA | 2022 | 4x | assumed | |
| EUC_MS_0058 | Fado | sativa | CULTIVATED | FRA | 2022 | 4x | assumed | |
| EUC_MS_0059 | Concerto | sativa | CULTIVATED | FRA | 2022 | 4x | assumed | |
| EUC_MS_006 | MILKY MAX | sativa | CULTIVATED | FRA | 2022 | 4x | assumed | |
| EUC_MS_0060 | Fanfare | sativa | CULTIVATED | FRA | 2022 | 4x | assumed | |
| EUC_MS_0061 | ArpÃ¨ge | sativa | CULTIVATED | FRA | 2022 | 4x | assumed | |
| EUC_MS_0062 | Daphne | sativa | CULTIVATED | FRA | 2022 | 4x | assumed | |
| EUC_MS_0063 | Europe | sativa | CULTIVATED | FRA | 2022 | 4x | assumed | |
| EUC_MS_0064 | Gavotte | sativa | CULTIVATED | FRA | 2022 | 4x | assumed | |
| EUC_MS_007 | Etincelle | sativa | CULTIVATED | FRA | 2022 | 4x | assumed | |
| EUC_MS_008 | SW Nexus | sativa | CULTIVATED | SWE | 2022 | 4x | assumed | |
| EUC_MS_0084 | Tequilla | sativa | CULTIVATED | FRA | 2022 | 4x | assumed | |
| EUC_MS_009 | Luzelle | sativa | CULTIVATED | FRA | 2022 | 4x | assumed | |
| EUC_MS_010 | Timbale | sativa | CULTIVATED | FRA | 2022 | 4x | assumed | |
| EUC_MS_0104 | Cezara | sativa | CULTIVATED | ROU | 2022 | 4x | assumed | |
| EUC_MS_011 | Luisante | sativa | CULTIVATED | FRA | 2022 | 4x | assumed | |
| EUC_MS_0110 | Lilly | sativa | CULTIVATED | HUN | 2022 | 4x | assumed | |
| EUC_MS_0111 | Szarvasi Kinga | sativa | CULTIVATED | HUN | 2022 | 4x | assumed | |

| code | name | taxon | status | country | batch | ploidy | ploidy_sorce | passportID |
|---|---|---|---|---|---|---|---|---|
| EUC_MS_0118 | Oslava | sativa | CULTIVATED | CZE | 2022 | 4x | assumed | |
| EUC_MS_012 | Holyna | sativa | CULTIVATED | CZE | 2022 | 4x | assumed | |
| EUC_MS_0121 | Zuzana | sativa | CULTIVATED | CZE | 2022 | 4x | assumed | |
| EUC_MS_0122 | Kamila | sativa | CULTIVATED | CZE | 2022 | 4x | assumed | |
| EUC_MS_0126 | Synliza | sativa | CULTIVATED | SVK | 2022 | 4x | assumed | |
| EUC_MS_0127 | Vanda | sativa | CULTIVATED | SVK | 2022 | 4x | assumed | |
| EUC_MS_0128 | MS-3/31 | sativa | CULTIVATED | SRB | 2022 | 4x | assumed | |
| EUC_MS_013 | K-22 | sativa | CULTIVATED | SRB | 2022 | 4x | assumed | |
| EUC_MS_0133 | Lu-928 | sativa | CULTIVATED | SRB | 2022 | 4x | assumed | |
| EUC_MS_014 | K-28 | sativa | CULTIVATED | SRB | 2022 | 4x | assumed | |
| EUC_MS_015 | Nigara | sativa | CULTIVATED | SRB | 2022 | 4x | assumed | |
| EUC_MS_0152 | Alfagraze | sativa | CULTIVATED | USA | 2022 | 4x | assumed | |
| EUC_MS_016 | Creno | sativa | CULTIVATED | DNK | 2022 | 4x | assumed | |
| EUC_MS_0162 | Biomass 08/09 | sativa | CULTIVATED | SRB | 2022 | 4x | assumed | |
| EUC_MS_017 | Tereza | sativa | CULTIVATED | CZE | 2022 | 4x | assumed | |
| EUC_MS_018 | Niva | sativa | CULTIVATED | CZE | 2022 | 4x | assumed | |
| EUC_MS_019 | Artemis | sativa | CULTIVATED | FRA | 2022 | 4x | assumed | |
| EUC_MS_020 | Flamande | sativa | LANDRACE | FRA | 2022 | 4x | assumed | FR001-1384 |
| EUC_MS_021 | Lukal | sativa | CULTIVATED | FRA | 2022 | 4x | assumed | |
| EUC_MS_022 | Ludelis | sativa | CULTIVATED | FRA | 2022 | 4x | assumed | |
| EUC_MS_023 | Magali | sativa | CULTIVATED | FRA | 2022 | 4x | assumed | |
| EUC_MS_024 | Coussouls | sativa | CULTIVATED | FRA | 2022 | 4x | assumed | |
| EUC_MS_025 | Meldor | sativa | CULTIVATED | FRA | 2022 | 4x | assumed | |
| EUC_MS_0252 | FG-CO316A3159 | sativa | CULTIVATED | USA | 2022 | 4x | assumed | |
| EUC_MS_0257 | alforex4 | sativa | CULTIVATED | USA | 2022 | 4x | assumed | |
| EUC_MS_026 | Janine | sativa | CULTIVATED | FRA | 2022 | 4x | assumed | FR001-6028 |
| EUC_MS_027 | LutÃ¨ce | sativa | CULTIVATED | FRA | 2022 | 4x | assumed | |
| EUC_MS_0271 | alforex19 | sativa | CULTIVATED | USA | 2022 | 4x | assumed | |
| EUC_MS_028 | Luxor | sativa | CULTIVATED | FRA | 2022 | 4x | assumed | FR001-6030 |
| EUC_MS_029 | Medalfa | sativa | CULTIVATED | FRA | 2022 | 4x | assumed | FR001-6031 |
| EUC_MS_030 | Mireille | sativa | CULTIVATED | FRA | 2022 | 4x | assumed | FR001-6032 |
| EUC_MS_031 | Luciole | sativa | CULTIVATED | FRA | 2022 | 4x | assumed | |
| EUC_MS_0312 | ACA 605 | sativa | CULTIVATED | ARG | 2022 | 4x | assumed | |
| EUC_MS_032 | Du Puits | sativa | CULTIVATED | FRA | 2022 | 4x | assumed | FR001-1225 |
| EUC_MS_033 | Ludigo | sativa | CULTIVATED | FRA | 2022 | 4x | assumed | |

| code | name | taxon | status | country | batch | ploidy | ploidy_sorce | passportID |
|---|---|---|---|---|---|---|---|---|
| EUC_MS_034 | Constans+ | sativa | CULTIVATED | FRA | 2022 | 4x | assumed | |
| EUC_MS_0346 | Franken Neu | sativa | CULTIVATED | DEU | 2022 | 4x | assumed | |
| EUC_MS_035 | Constans- | sativa | CULTIVATED | FRA | 2022 | 4x | assumed | |
| EUC_MS_0353 | Vela | sativa | CULTIVATED | POL | 2022 | 4x | assumed | |
| EUC_MS_036 | Marais de Challans | sativa | LANDRACE | FRA | 2022 | 4x | assumed | FR001-1662 |
| EUC_MS_0361 | Alpha | sativa | CULTIVATED | FRA | 2022 | 4x | assumed | |
| EUC_MS_0362 | Andela | sativa | CULTIVATED | FRA | 2022 | 4x | assumed | |
| EUC_MS_037 | Marais de Luçon | sativa | LANDRACE | FRA | 2022 | 4x | assumed | FR001-1659 |
| EUC_MS_0376 | Magnat | sativa | CULTIVATED | ROU | 2022 | 4x | assumed | |
| EUC_MS_0377 | Selena | sativa | CULTIVATED | ROU | 2022 | 4x | assumed | |
| EUC_MS_0379 | Fleetwood | sativa | CULTIVATED | DEU | 2022 | 4x | assumed | |
| EUC_MS_038 | Poitou | sativa | LANDRACE | FRA | 2022 | 4x | assumed | |
| EUC_MS_0380 | Catera | sativa | CULTIVATED | DEU | 2022 | 4x | assumed | |
| EUC_MS_0381 | Planet | sativa | CULTIVATED | DEU | 2022 | 4x | assumed | |
| EUC_MS_0382 | Oro | sativa | CULTIVATED | FRA | 2022 | 4x | assumed | |
| EUC_MS_0383 | Ranger | sativa | CULTIVATED | USA | 2022 | 4x | assumed | |
| EUC_MS_0384 | GalilÃ©e | sativa | CULTIVATED | ISR | 2022 | 4x | assumed | |
| EUC_MS_0385 | Fina | sativa | CULTIVATED | DEU | 2022 | 4x | assumed | |
| EUC_MS_039 | Poitou Mirebeau | sativa | LANDRACE | FRA | 2022 | 4x | assumed | FR001-2139 |
| EUC_MS_040 | Provence | sativa | LANDRACE | FRA | 2022 | 4x | assumed | |
| EUC_MS_041 | Boyarville | sativa | LANDRACE | FRA | 2022 | 4x | assumed | |
| EUC_MS_042 | Verdor | sativa | CULTIVATED | FRA | 2022 | 4x | assumed | |
| EUC_MS_043 | Bardine | sativa | CULTIVATED | FRA | 2022 | 4x | assumed | |
| EUC_MS_044 | Barnard | sativa | CULTIVATED | FRA | 2022 | 4x | assumed | |
| EUC_MS_045 | Everest | sativa | CULTIVATED | FRA | 2022 | 4x | assumed | |
| EUC_MS_046 | Soraya | sativa | CULTIVATED | FRA | 2022 | 4x | assumed | |
| EUC_MS_047 | Volga | sativa | CULTIVATED | FRA | 2022 | 4x | assumed | |
| EUC_MS_048 | Alexis | sativa | CULTIVATED | FRA | 2022 | 4x | assumed | |
| EUC_MS_049 | Alize | sativa | CULTIVATED | FRA | 2022 | 4x | assumed | |
| EUC_MS_050 | Beauvoisin | sativa | LANDRACE | FRA | 2022 | 4x | assumed | |
| EUC_MS_051 | Sitel | sativa | CULTIVATED | FRA | 2022 | 4x | assumed | |
| EUC_MS_052 | Barmed | sativa | CULTIVATED | FRA | 2022 | 4x | assumed | |
| EUC_MS_053 | Ecotype lautrec | sativa | LANDRACE | FRA | 2022 | 4x | assumed | |
| EUC_MS_054 | Barfleur | sativa | CULTIVATED | FRA | 2022 | 4x | assumed | |
| EUC_MS_055 | Barallix | sativa | CULTIVATED | FRA | 2022 | 4x | assumed | |

| code | name | taxon | status | country | batch | ploidy | ploidy_sorce | passportID |
|---|---|---|---|---|---|---|---|---|
| EUC_MS_056 | Aveyron2011 | sativa | LANDRACE | FRA | 2022 | 4x | assumed | |
| EUC_MS_057 | Barlydia | sativa | CULTIVATED | FRA | 2022 | 4x | assumed | |
| EUC_MS_058 | Fado | sativa | CULTIVATED | FRA | 2022 | 4x | assumed | |
| EUC_MS_059 | Concerto | sativa | CULTIVATED | FRA | 2022 | 4x | assumed | |
| EUC_MS_060 | Fanfare | sativa | CULTIVATED | FRA | 2022 | 4x | assumed | |
| EUC_MS_061 | ArpÃ¨ge | sativa | CULTIVATED | FRA | 2022 | 4x | assumed | |
| EUC_MS_062 | Daphne | sativa | CULTIVATED | FRA | 2022 | 4x | assumed | |
| EUC_MS_063 | Europe | sativa | CULTIVATED | FRA | 2022 | 4x | assumed | |
| EUC_MS_064 | Gavotte | sativa | CULTIVATED | FRA | 2022 | 4x | assumed | |
| EUC_MS_065 | Neptune | sativa | CULTIVATED | FRA | 2022 | 4x | assumed | |
| EUC_MS_066 | Salsa | sativa | CULTIVATED | FRA | 2022 | 4x | assumed | |
| EUC_MS_067 | Sibemol | sativa | CULTIVATED | FRA | 2022 | 4x | assumed | |
| EUC_MS_068 | Symphonie | sativa | CULTIVATED | FRA | 2022 | 4x | assumed | |
| EUC_MS_069 | Zenith | sativa | CULTIVATED | FRA | 2022 | 4x | assumed | |
| EUC_MS_070 | FD1 White flower | sativa | CULTIVATED | FRA | 2022 | 4x | assumed | |
| EUC_MS_071 | FD2 Dark flower | sativa | CULTIVATED | FRA | 2022 | 4x | assumed | |
| EUC_MS_072 | Harpe | sativa | CULTIVATED | FRA | 2022 | 4x | assumed | |
| EUC_MS_073 | Diane | sativa | CULTIVATED | FRA | 2022 | 4x | assumed | |
| EUC_MS_074 | Exquise | sativa | CULTIVATED | FRA | 2022 | 4x | assumed | |
| EUC_MS_075 | Asmara | sativa | CULTIVATED | FRA | 2022 | 4x | assumed | |
| EUC_MS_076 | Felicia | sativa | CULTIVATED | FRA | 2022 | 4x | assumed | |
| EUC_MS_077 | Idylle | sativa | CULTIVATED | FRA | 2022 | 4x | assumed | |
| EUC_MS_078 | Rachel | sativa | CULTIVATED | FRA | 2022 | 4x | assumed | |
| EUC_MS_079 | Nectarine | sativa | CULTIVATED | FRA | 2022 | 4x | assumed | |
| EUC_MS_080 | Riana | sativa | CULTIVATED | FRA | 2022 | 4x | assumed | |
| EUC_MS_081 | Nutrix | sativa | CULTIVATED | FRA | 2022 | 4x | assumed | |
| EUC_MS_082 | Milky blue | sativa | CULTIVATED | FRA | 2022 | 4x | assumed | |
| EUC_MS_083 | Occitane | sativa | CULTIVATED | FRA | 2022 | 4x | assumed | |
| EUC_MS_084 | Tequilla | sativa | CULTIVATED | FRA | 2022 | 4x | assumed | |
| EUC_MS_085 | Excelle | sativa | CULTIVATED | FRA | 2022 | 4x | assumed | |
| EUC_MS_086 | L2946 | sativa | CULTIVATED | FRA | 2022 | 4x | assumed | |
| EUC_MS_087 | L3074 | sativa | CULTIVATED | FRA | 2022 | 4x | assumed | |
| EUC_MS_088 | L2796 | sativa | CULTIVATED | FRA | 2022 | 4x | assumed | |
| EUC_MS_089 | L4158 | sativa | CULTIVATED | FRA | 2022 | 4x | assumed | |
| EUC_MS_090 | Aliso | sativa | CULTIVATED | FRA | 2022 | 4x | assumed | |

| code | name | taxon | status | country | batch | ploidy | ploidy_sorce | passportID |
|---|---|---|---|---|---|---|---|---|
| EUC_MS_091 | Kali | sativa | CULTIVATED | FRA | 2022 | 4x | assumed | |
| EUC_MS_092 | Babelle | sativa | CULTIVATED | FRA | 2022 | 4x | assumed | |
| EUC_MS_093 | Belfeuil | sativa | CULTIVATED | FRA | 2022 | 4x | assumed | |
| EUC_MS_094 | Canelle | sativa | CULTIVATED | FRA | 2022 | 4x | assumed | |
| EUC_MS_095 | Milfeuil | sativa | CULTIVATED | FRA | 2022 | 4x | assumed | |
| EUC_MS_096 | Prunelle | sativa | CULTIVATED | FRA | 2022 | 4x | assumed | |
| EUC_MS_097 | RGT Fidelle | sativa | CULTIVATED | FRA | 2022 | 4x | assumed | |
| EUC_MS_098 | Vermont | sativa | CULTIVATED | FRA | 2022 | 4x | assumed | |
| EUC_MS_099 | Orca | sativa | CULTIVATED | FRA | 2022 | 4x | assumed | |
| EUC_MS_100 | Ileana | sativa | CULTIVATED | ROU | 2022 | 4x | assumed | |
| EUC_MS_1009 | NA | sativa | CULTIVATED | NA | 2022 | 4x | assumed | |
| EUC_MS_101 | Pompilia | sativa | CULTIVATED | ROU | 2022 | 4x | assumed | |
| EUC_MS_1010 | NA | sativa | CULTIVATED | NA | 2022 | 4x | assumed | |
| EUC_MS_1011 | NA | sativa | CULTIVATED | NA | 2022 | 4x | assumed | |
| EUC_MS_1012 | NA | sativa | CULTIVATED | NA | 2022 | 4x | assumed | |
| EUC_MS_1013 | NA | sativa | CULTIVATED | NA | 2022 | 4x | assumed | |
| EUC_MS_1014 | NA | sativa | CULTIVATED | NA | 2022 | 4x | assumed | |
| EUC_MS_1015 | NA | sativa | CULTIVATED | NA | 2022 | 4x | assumed | |
| EUC_MS_1016 | NA | sativa | CULTIVATED | NA | 2022 | 4x | assumed | |
| EUC_MS_1017 | NA | sativa | CULTIVATED | NA | 2022 | 4x | assumed | |
| EUC_MS_1018 | romanica | falcata | WILD | RUS | 2022 | 4x | assumed | |
| EUC_MS_1019 | quasifalcata | falcata | WILD | RUS | 2022 | 4x | assumed | |
| EUC_MS_102 | Daniela | sativa | CULTIVATED | ROU | 2022 | 4x | assumed | |
| EUC_MS_1021 | Krasnokutskaya | sativa | WILD | UKR | 2022 | 4x | assumed | |
| EUC_MS_1022 | Maron | sativa | WILD | FRA | 2022 | 4x | assumed | |
| EUC_MS_1023 | Malzeville | sativa | WILD | FRA | 2022 | 4x | assumed | |
| EUC_MS_1024 | Monte Oscuro | sativa | WILD | ESP | 2022 | 4x | assumed | FR001-2011 |
| EUC_MS_1025 | Villanueva de Jara | sativa | WILD | ESP | 2022 | 4x | assumed | |
| EUC_MS_1026 | Villamajor | sativa | WILD | ESP | 2022 | 4x | assumed | |
| EUC_MS_1027 | Pancrudo | sativa | WILD | ESP | 2022 | 4x | assumed | |
| EUC_MS_1028 | Anik | sativa | CULTIVATED | CAN | 2022 | 4x | assumed | |
| EUC_MS_1029 | GabÃ¨s | sativa | LANDRACE | TUN | 2022 | 4x | assumed | |
| EUC_MS_103 | Catinca | sativa | CULTIVATED | ROU | 2022 | 4x | assumed | |
| EUC_MS_1030 | Crau | sativa | LANDRACE | FRA | 2022 | 4x | assumed | FR001-1176 |
| EUC_MS_1031 | Demnate3 | sativa | LANDRACE | MAR | 2022 | 4x | assumed | |

| code | name | taxon | status | country | batch | ploidy | ploidy_sorce | passportID |
|---|---|---|---|---|---|---|---|---|
| EUC_MS_1032 | DRA15 | sativa | LANDRACE | MAR | 2022 | 4x | assumed | FR001-1221 |
| EUC_MS_1033 | Atlas | sativa | LANDRACE | MAR | 2022 | 4x | assumed | FR001-1088 |
| EUC_MS_1034 | ZIZ10 | sativa | LANDRACE | MAR | 2022 | 4x | assumed | FR001-2525 |
| EUC_MS_1035 | NA | sativa | CULTIVATED | NA | 2022 | 4x | assumed | |
| EUC_MS_1036 | NA | sativa | CULTIVATED | NA | 2022 | 4x | assumed | |
| EUC_MS_1037 | NA | sativa | CULTIVATED | NA | 2022 | 4x | assumed | |
| EUC_MS_104 | Cezara | sativa | CULTIVATED | ROU | 2022 | 4x | assumed | |
| EUC_MS_105 | Mihaela | sativa | CULTIVATED | ROU | 2022 | 4x | assumed | |
| EUC_MS_106 | Liliana | sativa | CULTIVATED | ROU | 2022 | 4x | assumed | |
| EUC_MS_107 | Teodora | sativa | CULTIVATED | ROU | 2022 | 4x | assumed | |
| EUC_MS_108 | Anna | sativa | CULTIVATED | HUN | 2022 | 4x | assumed | |
| EUC_MS_109 | Viktoria | sativa | CULTIVATED | HUN | 2022 | 4x | assumed | |
| EUC_MS_110 | Lilly | sativa | CULTIVATED | HUN | 2022 | 4x | assumed | |
| EUC_MS_111 | Szarvasi Kinga | sativa | CULTIVATED | HUN | 2022 | 4x | assumed | |
| EUC_MS_112 | Vega | sativa | CULTIVATED | HUN | 2022 | 4x | assumed | |
| EUC_MS_113 | Jarka | sativa | CULTIVATED | CZE | 2022 | 4x | assumed | |
| EUC_MS_114 | Jitka | sativa | CULTIVATED | CZE | 2022 | 4x | assumed | |
| EUC_MS_115 | Magda | sativa | CULTIVATED | CZE | 2022 | 4x | assumed | |
| EUC_MS_116 | Morava | sativa | CULTIVATED | CZE | 2022 | 4x | assumed | |
| EUC_MS_117 | Ã–ki-I | sativa | CULTIVATED | HUN | 2022 | 4x | assumed | |
| EUC_MS_118 | Oslava | sativa | CULTIVATED | CZE | 2022 | 4x | assumed | |
| EUC_MS_119 | Palava | sativa | CULTIVATED | CZE | 2022 | 4x | assumed | |
| EUC_MS_120 | Vlasta | sativa | CULTIVATED | CZE | 2022 | 4x | assumed | |
| EUC_MS_121 | Zuzana | sativa | CULTIVATED | CZE | 2022 | 4x | assumed | |
| EUC_MS_122 | Kamila | sativa | CULTIVATED | CZE | 2022 | 4x | assumed | |
| EUC_MS_123 | Litava | sativa | CULTIVATED | CZE | 2022 | 4x | assumed | |
| EUC_MS_124 | Vali | sativa | CULTIVATED | SVK | 2022 | 4x | assumed | |
| EUC_MS_125 | Lucia | sativa | CULTIVATED | SVK | 2022 | 4x | assumed | |
| EUC_MS_126 | Synliza | sativa | CULTIVATED | SVK | 2022 | 4x | assumed | |
| EUC_MS_127 | Vanda | sativa | CULTIVATED | SVK | 2022 | 4x | assumed | |
| EUC_MS_128 | MS-3/31 | sativa | CULTIVATED | SRB | 2022 | 4x | assumed | |
| EUC_MS_129 | MS-3/62 | sativa | CULTIVATED | SRB | 2022 | 4x | assumed | |
| EUC_MS_130 | MS-3/16 | sativa | CULTIVATED | SRB | 2022 | 4x | assumed | |
| EUC_MS_131 | Lu-323L | sativa | CULTIVATED | SRB | 2022 | 4x | assumed | |
| EUC_MS_132 | MS-5/9 | sativa | CULTIVATED | SRB | 2022 | 4x | assumed | |

| code | name | taxon | status | country | batch | ploidy | ploidy_sorce | passportID |
|---|---|---|---|---|---|---|---|---|
| EUC_MS_133 | Lu-928 | sativa | CULTIVATED | SRB | 2022 | 4x | assumed | |
| EUC_MS_134 | K-42 | sativa | CULTIVATED | SRB | 2022 | 4x | assumed | |
| EUC_MS_135 | MS-5/64 | sativa | CULTIVATED | SRB | 2022 | 4x | assumed | |
| EUC_MS_136 | NS Jelena | sativa | CULTIVATED | SRB | 2022 | 4x | assumed | |
| EUC_MS_137 | Nera | sativa | CULTIVATED | SRB | 2022 | 4x | assumed | |
| EUC_MS_138 | NS Alfa | sativa | CULTIVATED | SRB | 2022 | 4x | assumed | |
| EUC_MS_139 | NS Mediana ZMS V | sativa | CULTIVATED | SRB | 2022 | 4x | assumed | |
| EUC_MS_140 | PH1 | sativa | CULTIVATED | SRB | 2022 | 4x | assumed | |
| EUC_MS_141 | PH2 | sativa | CULTIVATED | SRB | 2022 | 4x | assumed | |
| EUC_MS_142 | F2 | sativa | CULTIVATED | SRB | 2022 | 4x | assumed | |
| EUC_MS_143 | F3 | sativa | CULTIVATED | SRB | 2022 | 4x | assumed | |
| EUC_MS_144 | Banat 46 | sativa | CULTIVATED | SRB | 2022 | 4x | assumed | |
| EUC_MS_145 | HS Pecy 13/13 | sativa | CULTIVATED | SRB | 2022 | 4x | assumed | |
| EUC_MS_146 | HS RSI 20 13/13 | sativa | CULTIVATED | SRB | 2022 | 4x | assumed | |
| EUC_MS_147 | Pop 35/3 | sativa | CULTIVATED | SRB | 2022 | 4x | assumed | |
| EUC_MS_148 | Pop 7 Arabita | sativa | CULTIVATED | SRB | 2022 | 4x | assumed | |
| EUC_MS_149 | Jelena svarc | sativa | CULTIVATED | SRB | 2022 | 4x | assumed | |
| EUC_MS_150 | Bulldog 805 | sativa | CULTIVATED | USA | 2022 | 4x | assumed | |
| EUC_MS_151 | Bulldog 505 | sativa | CULTIVATED | USA | 2022 | 4x | assumed | |
| EUC_MS_152 | Alfagraze | sativa | CULTIVATED | USA | 2022 | 4x | assumed | |
| EUC_MS_153 | Amerigraze 702 | sativa | CULTIVATED | USA | 2022 | 4x | assumed | |
| EUC_MS_154 | Roxana | sativa | CULTIVATED | ROU | 2022 | 4x | assumed | |
| EUC_MS_155 | Sandra | sativa | CULTIVATED | ROU | 2022 | 4x | assumed | |
| EUC_MS_156 | Madalina | sativa | CULTIVATED | ROU | 2022 | 4x | assumed | |
| EUC_MS_157 | Danka | sativa | CULTIVATED | SRB | 2022 | 4x | assumed | |
| EUC_MS_158 | Pop 25 US | sativa | CULTIVATED | SRB | 2022 | 4x | assumed | |
| EUC_MS_159 | Pop 27 US | sativa | CULTIVATED | SRB | 2022 | 4x | assumed | |
| EUC_MS_160 | Pop 30 US | sativa | CULTIVATED | SRB | 2022 | 4x | assumed | |
| EUC_MS_161 | Nijagara AI+ | sativa | CULTIVATED | SRB | 2022 | 4x | assumed | |
| EUC_MS_162 | Biomass 08/09 | sativa | CULTIVATED | SRB | 2022 | 4x | assumed | |
| EUC_MS_163 | Baghadadi | sativa | CULTIVATED | IRN | 2022 | 4x | assumed | |
| EUC_MS_164 | HS Nera | sativa | CULTIVATED | SRB | 2022 | 4x | assumed | |
| EUC_MS_165 | HS Nijagara | sativa | CULTIVATED | SRB | 2022 | 4x | assumed | |
| EUC_MS_166 | NS Medija | sativa | CULTIVATED | SRB | 2022 | 4x | assumed | |
| EUC_MS_167 | NS Diva | sativa | CULTIVATED | SRB | 2022 | 4x | assumed | |

| code | name | taxon | status | country | batch | ploidy | ploidy_sorce | passportID |
|---|---|---|---|---|---|---|---|---|
| EUC_MS_168 | UASRB | sativa | CULTIVATED | SRB | 2022 | 4x | assumed | |
| EUC_MS_169 | Pop UA | sativa | CULTIVATED | SRB | 2022 | 4x | assumed | |
| EUC_MS_170 | NS Gora | sativa | CULTIVATED | SRB | 2022 | 4x | assumed | |
| EUC_MS_171 | HS Pecy 08/08 | sativa | CULTIVATED | SRB | 2022 | 4x | assumed | |
| EUC_MS_172 | Novosadanka H11 | sativa | CULTIVATED | SRB | 2022 | 4x | assumed | |
| EUC_MS_173 | Rasinka | sativa | CULTIVATED | SRB | 2022 | 4x | assumed | |
| EUC_MS_174 | 4 SYN (1) | sativa | CULTIVATED | SRB | 2022 | 4x | assumed | |
| EUC_MS_175 | Kasni 08/08 | sativa | CULTIVATED | SRB | 2022 | 4x | assumed | |
| EUC_MS_176 | HS Hyliki 08/08 | sativa | CULTIVATED | SRB | 2022 | 4x | assumed | |
| EUC_MS_177 | HS Bulldog 505 | sativa | CULTIVATED | SRB | 2022 | 4x | assumed | |
| EUC_MS_178 | HS Bulldog 805 | sativa | CULTIVATED | SRB | 2022 | 4x | assumed | |
| EUC_MS_179 | N20 HS | sativa | CULTIVATED | SRB | 2022 | 4x | assumed | |
| EUC_MS_180 | N21 HS | sativa | CULTIVATED | SRB | 2022 | 4x | assumed | |
| EUC_MS_181 | N22 HS | sativa | CULTIVATED | SRB | 2022 | 4x | assumed | |
| EUC_MS_182 | N23 HS | sativa | CULTIVATED | SRB | 2022 | 4x | assumed | |
| EUC_MS_183 | SW LU2168 | sativa | CULTIVATED | SWE | 2022 | 4x | assumed | |
| EUC_MS_184 | SW LU2189 | sativa | CULTIVATED | SWE | 2022 | 4x | assumed | |
| EUC_MS_185 | SW LU2190 | sativa | CULTIVATED | SWE | 2022 | 4x | assumed | |
| EUC_MS_186 | SW LU2191 | sativa | CULTIVATED | SWE | 2022 | 4x | assumed | |
| EUC_MS_187 | SW LU2193 | sativa | CULTIVATED | SWE | 2022 | 4x | assumed | |
| EUC_MS_188 | SW LU2195 | sativa | CULTIVATED | SWE | 2022 | 4x | assumed | |
| EUC_MS_189 | SW LU2196 | sativa | CULTIVATED | SWE | 2022 | 4x | assumed | |
| EUC_MS_190 | SW LU2197 | sativa | CULTIVATED | SWE | 2022 | 4x | assumed | |
| EUC_MS_191 | SW LU2210 | sativa | CULTIVATED | SWE | 2022 | 4x | assumed | |
| EUC_MS_192 | SW LU2220 | sativa | CULTIVATED | SWE | 2022 | 4x | assumed | |
| EUC_MS_193 | SW LU2227 | sativa | CULTIVATED | SWE | 2022 | 4x | assumed | |
| EUC_MS_194 | SW LU2228 | sativa | CULTIVATED | SWE | 2022 | 4x | assumed | |
| EUC_MS_195 | SW LU2229 | sativa | CULTIVATED | SWE | 2022 | 4x | assumed | |
| EUC_MS_196 | Julus | sativa | CULTIVATED | SWE | 2022 | 4x | assumed | |
| EUC_MS_197 | Lesina | sativa | CULTIVATED | SWE | 2022 | 4x | assumed | |
| EUC_MS_198 | PR55V48 | sativa | CULTIVATED | ROU | 2022 | 4x | assumed | |
| EUC_MS_199 | PR54V09 | sativa | CULTIVATED | ROU | 2022 | 4x | assumed | |
| EUC_MS_200 | Radius | sativa | CULTIVATED | POL | 2022 | 4x | assumed | |
| EUC_MS_201 | Jenny | sativa | CULTIVATED | SWE | 2022 | 4x | assumed | |
| EUC_MS_202 | Sverre | sativa | CULTIVATED | SWE | 2022 | 4x | assumed | |

| code | name | taxon | status | country | batch | ploidy | ploidy_sorce | passportID |
|---|---|---|---|---|---|---|---|---|
| EUC_MS_203 | Mega | sativa | CULTIVATED | SWE | 2022 | 4x | assumed | |
| EUC_MS_204 | Alfa ll | sativa | CULTIVATED | SWE | 2022 | 4x | assumed | |
| EUC_MS_205 | Pondus | sativa | CULTIVATED | SWE | 2022 | 4x | assumed | |
| EUC_MS_206 | Vertus | sativa | CULTIVATED | SWE | 2022 | 4x | assumed | |
| EUC_MS_207 | Live | sativa | CULTIVATED | NOR | 2022 | 4x | assumed | |
| EUC_MS_208 | Netun | sativa | CULTIVATED | SWE | 2022 | 4x | assumed | |
| EUC_MS_209 | Prista 3 | sativa | CULTIVATED | BGR | 2022 | 4x | assumed | |
| EUC_MS_210 | Prista 4 | sativa | CULTIVATED | BGR | 2022 | 4x | assumed | |
| EUC_MS_211 | Prista 5 | sativa | CULTIVATED | BGR | 2022 | 4x | assumed | |
| EUC_MS_212 | Roli | sativa | CULTIVATED | BGR | 2022 | 4x | assumed | |
| EUC_MS_213 | Ulstar | sativa | CULTIVATED | POL | 2022 | 4x | assumed | |
| EUC_MS_214 | Maris Kabul | sativa | CULTIVATED | GBR | 2022 | 4x | assumed | |
| EUC_MS_215 | Maris Phoenix | sativa | CULTIVATED | GBR | 2022 | 4x | assumed | |
| EUC_MS_216 | Maga | sativa | CULTIVATED | ITA | 2022 | 4x | assumed | |
| EUC_MS_217 | Giulia | sativa | CULTIVATED | ITA | 2022 | 4x | assumed | |
| EUC_MS_218 | Blue moon | sativa | CULTIVATED | ITA | 2022 | 4x | assumed | |
| EUC_MS_219 | Camporegio | sativa | CULTIVATED | ITA | 2022 | 4x | assumed | |
| EUC_MS_2191 | Pioneer | sativa | CULTIVATED | transmitted by CHN | 2022 | 4x | assumed | |
| EUC_MS_2192 | WL168HQ | sativa | CULTIVATED | transmitted by CHN | 2022 | 4x | assumed | |
| EUC_MS_2193 | WL440HQ | sativa | CULTIVATED | transmitted by CHN | 2022 | 4x | assumed | |
| EUC_MS_2194 | WL363HQ | sativa | CULTIVATED | transmitted by CHN | 2022 | 4x | assumed | |
| EUC_MS_2195 | WL656HQ | sativa | CULTIVATED | transmitted by CHN | 2022 | 4x | assumed | |
| EUC_MS_2196 | Kehan | sativa | CULTIVATED | transmitted by CHN | 2022 | 4x | assumed | |
| EUC_MS_2197 | WL354HQ | sativa | CULTIVATED | transmitted by CHN | 2022 | 4x | assumed | |
| EUC_MS_2198 | WL903 | sativa | CULTIVATED | transmitted by CHN | 2022 | 4x | assumed | |
| EUC_MS_2199 | WL525HQ | sativa | CULTIVATED | transmitted by CHN | 2022 | 4x | assumed | |
| EUC_MS_220 | Verbena | sativa | CULTIVATED | ITA | 2022 | 4x | assumed | |
| EUC_MS_2200 | WL298HQ | sativa | CULTIVATED | transmitted by CHN | 2022 | 4x | assumed | |
| EUC_MS_2201 | WL319HQ | sativa | CULTIVATED | transmitted by CHN | 2022 | 4x | assumed | |
| EUC_MS_2202 | WL353HQ | sativa | CULTIVATED | transmitted by CHN | 2022 | 4x | assumed | |
| EUC_MS_2203 | WL712 | sativa | CULTIVATED | transmitted by CHN | 2022 | 4x | assumed | |
| EUC_MS_2204 | Central | sativa | CULTIVATED | transmitted by CHN | 2022 | 4x | assumed | |
| EUC_MS_2205 | Claudia | sativa | CULTIVATED | transmitted by CHN | 2022 | 4x | assumed | |
| EUC_MS_2206 | WL366HQ | sativa | CULTIVATED | transmitted by CHN | 2022 | 4x | assumed | |
| EUC_MS_2207 | WL343HQ | sativa | CULTIVATED | transmitted by CHN | 2022 | 4x | assumed | |

| code | name | taxon | status | country | batch | ploidy | ploidy_sorce | passportID |
| --- | --- | --- | --- | --- | --- | --- | --- | --- |
| EUC_MS_2208 | Sardi 10 | sativa | CULTIVATED | transmitted by CHN | 2022 | 4x | assumed | |
| EUC_MS_2209 | Eureka+ | sativa | CULTIVATED | transmitted by CHN | 2022 | 4x | assumed | |
| EUC_MS_221 | Garisenda | sativa | CULTIVATED | ITA | 2022 | 4x | assumed | |
| EUC_MS_2210 | Bara 416WET | sativa | CULTIVATED | transmitted by CHN | 2022 | 4x | assumed | |
| EUC_MS_2211 | Bara 310SC | sativa | CULTIVATED | transmitted by CHN | 2022 | 4x | assumed | |
| EUC_MS_2212 | Bara 420YQ | sativa | CULTIVATED | transmitted by CHN | 2022 | 4x | assumed | |
| EUC_MS_2213 | Blue moon | sativa | CULTIVATED | transmitted by CHN | 2022 | 4x | assumed | |
| EUC_MS_2214 | Pegasis | sativa | CULTIVATED | transmitted by CHN | 2022 | 4x | assumed | |
| EUC_MS_2215 | Paola | sativa | CULTIVATED | transmitted by CHN | 2022 | 4x | assumed | |
| EUC_MS_2216 | Bara 218TR | sativa | CULTIVATED | transmitted by CHN | 2022 | 4x | assumed | |
| EUC_MS_2217 | Sanditi | sativa | CULTIVATED | transmitted by CHN | 2022 | 4x | assumed | |
| EUC_MS_2218 | Longnan NO.1 | sativa | CULTIVATED | transmitted by CHN | 2022 | 4x | assumed | |
| EUC_MS_2219 | Aurora | sativa | CULTIVATED | transmitted by CHN | 2022 | 4x | assumed | |
| EUC_MS_222 | Azzurra | sativa | CULTIVATED | ITA | 2022 | 4x | assumed | |
| EUC_MS_2220 | Sardi 7 | sativa | CULTIVATED | transmitted by CHN | 2022 | 4x | assumed | |
| EUC_MS_2221 | Alfaqueen | sativa | CULTIVATED | transmitted by CHN | 2022 | 4x | assumed | |
| EUC_MS_2222 | WL108HQ | sativa | CULTIVATED | transmitted by CHN | 2022 | 4x | assumed | |
| EUC_MS_2223 | Nongjing NO.8 | sativa | CULTIVATED | transmitted by CHN | 2022 | 4x | assumed | |
| EUC_MS_2224 | Sardi 5 | sativa | CULTIVATED | transmitted by CHN | 2022 | 4x | assumed | |
| EUC_MS_2225 | Nongjing NO.1 | sativa | CULTIVATED | transmitted by CHN | 2022 | 4x | assumed | |
| EUC_MS_2226 | Yangling | sativa | CULTIVATED | transmitted by CHN | 2022 | 4x | assumed | |
| EUC_MS_2227 | Longdong | sativa | CULTIVATED | transmitted by CHN | 2022 | 4x | assumed | |
| EUC_MS_2228 | Aihe NO.1 | sativa | CULTIVATED | transmitted by CHN | 2022 | 4x | assumed | |
| EUC_MS_2229 | Aohan | sativa | CULTIVATED | transmitted by CHN | 2022 | 4x | assumed | |
| EUC_MS_223 | Robot | sativa | CULTIVATED | ITA | 2022 | 4x | assumed | |
| EUC_MS_2230 | WL252HQ | sativa | CULTIVATED | transmitted by CHN | 2022 | 4x | assumed | |
| EUC_MS_2231 | WL156HQ | sativa | CULTIVATED | transmitted by CHN | 2022 | 4x | assumed | |
| EUC_MS_2232 | WL198HQ | sativa | CULTIVATED | transmitted by CHN | 2022 | 4x | assumed | |
| EUC_MS_2233 | WL313HQ | sativa | CULTIVATED | transmitted by CHN | 2022 | 4x | assumed | |
| EUC_MS_2234 | WL543HQ | sativa | CULTIVATED | transmitted by CHN | 2022 | 4x | assumed | |
| EUC_MS_2235 | NSJELENA | sativa | CULTIVATED | transmitted by CHN | 2022 | 4x | assumed | |
| EUC_MS_2236 | NSALFA | sativa | CULTIVATED | transmitted by CHN | 2022 | 4x | assumed | |
| EUC_MS_2237 | Gannong NO.3 | sativa | CULTIVATED | transmitted by CHN | 2022 | 4x | assumed | |
| EUC_MS_2238 | Nijagara | sativa | CULTIVATED | transmitted by CHN | 2022 | 4x | assumed | |
| EUC_MS_2239 | Zhongmu NO.1 | sativa | CULTIVATED | transmitted by CHN | 2022 | 4x | assumed | |

| code | name | taxon | status | country | batch | ploidy | ploidy_sorce | passportID |
|---|---|---|---|---|---|---|---|---|
| EUC_MS_224 | Beatrix | sativa | CULTIVATED | ITA | 2022 | 4x | assumed | |
| EUC_MS_2240 | Nera | sativa | CULTIVATED | transmitted by CHN | 2022 | 4x | assumed | |
| EUC_MS_225 | Classe | sativa | CULTIVATED | ITA | 2022 | 4x | assumed | |
| EUC_MS_226 | Lodi | sativa | CULTIVATED | ITA | 2022 | 4x | assumed | |
| EUC_MS_227 | Colosseo | sativa | CULTIVATED | ITA | 2022 | 4x | assumed | |
| EUC_MS_228 | Prot1 G3 | sativa | CULTIVATED | FRA | 2022 | 4x | assumed | |
| EUC_MS_229 | Ecotipo Perugino | sativa | LANDRACE | ITA | 2022 | 4x | assumed | |
| EUC_MS_230 | Friulana | sativa | LANDRACE | ITA | 2022 | 4x | assumed | |
| EUC_MS_231 | Romagnola | sativa | LANDRACE | ITA | 2022 | 4x | assumed | |
| EUC_MS_232 | Leonicena | sativa | LANDRACE | ITA | 2022 | 4x | assumed | |
| EUC_MS_233 | Cremonese | sativa | LANDRACE | ITA | 2022 | 4x | assumed | |
| EUC_MS_234 | Marchigiano | sativa | LANDRACE | ITA | 2022 | 4x | assumed | |
| EUC_MS_235 | Vogherese | sativa | LANDRACE | ITA | 2022 | 4x | assumed | |
| EUC_MS_236 | Prosementi bologna | sativa | LANDRACE | ITA | 2022 | 4x | assumed | |
| EUC_MS_237 | Italia Centrale | sativa | LANDRACE | ITA | 2022 | 4x | assumed | |
| EUC_MS_238 | Letizia | sativa | CULTIVATED | ITA | 2022 | 4x | assumed | |
| EUC_MS_239 | Picena GR | sativa | CULTIVATED | ITA | 2022 | 4x | assumed | |
| EUC_MS_240 | Polesana | sativa | LANDRACE | ITA | 2022 | 4x | assumed | FR001-2144 |
| EUC_MS_241 | 4 Cascine | sativa | CULTIVATED | ITA | 2022 | 4x | assumed | |
| EUC_MS_242 | La Bella Campagnola | sativa | CULTIVATED | ITA | 2022 | 4x | assumed | |
| EUC_MS_243 | Emiliana | sativa | CULTIVATED | ITA | 2022 | 4x | assumed | |
| EUC_MS_244 | Aragon | sativa | LANDRACE | ESP | 2022 | 4x | assumed | |
| EUC_MS_245 | FG-CO416A3360 | sativa | CULTIVATED | USA | 2022 | 4x | assumed | |
| EUC_MS_246 | FG-CO516SN207 | sativa | CULTIVATED | USA | 2022 | 4x | assumed | |
| EUC_MS_247 | FG-CO416C4164 | sativa | CULTIVATED | USA | 2022 | 4x | assumed | |
| EUC_MS_248 | FG-CO316ML161 | sativa | CULTIVATED | USA | 2022 | 4x | assumed | |
| EUC_MS_249 | FG-CO516SN208 | sativa | CULTIVATED | USA | 2022 | 4x | assumed | |
| EUC_MS_250 | FG-CO616ST231 | sativa | CULTIVATED | USA | 2022 | 4x | assumed | |
| EUC_MS_251 | FG-CO216ML162 | sativa | CULTIVATED | USA | 2022 | 4x | assumed | |
| EUC_MS_252 | FG-CO316A3159 | sativa | CULTIVATED | USA | 2022 | 4x | assumed | |
| EUC_MS_253 | FG-CO316ML134 | sativa | CULTIVATED | USA | 2022 | 4x | assumed | |
| EUC_MS_254 | alforex1 | sativa | CULTIVATED | USA | 2022 | 4x | assumed | |
| EUC_MS_255 | alforex2 | sativa | CULTIVATED | USA | 2022 | 4x | assumed | |
| EUC_MS_256 | alforex3 | sativa | CULTIVATED | USA | 2022 | 4x | assumed | |
| EUC_MS_257 | alforex4 | sativa | CULTIVATED | USA | 2022 | 4x | assumed | |

| code | name | taxon | status | country | batch | ploidy | ploidy_sorce | passportID |
|---|---|---|---|---|---|---|---|---|
| EUC_MS_258 | alforex5 | sativa | CULTIVATED | USA | 2022 | 4x | assumed | |
| EUC_MS_2581 | Miechowska | sativa | CULTIVATED | POL | 2022 | 4x | assumed | |
| EUC_MS_2582 | TACHIWAKABA | sativa | CULTIVATED | JPN | 2022 | 4x | assumed | |
| EUC_MS_2583 | KITAWAKABA | sativa | CULTIVATED | JPN | 2022 | 4x | assumed | |
| EUC_MS_2584 | SEWA | sativa | CULTIVATED | EGY | 2022 | 4x | assumed | |
| EUC_MS_2585 | Omskaya 2251 | sativa | WILD | UKR | 2022 | 4x | assumed | |
| EUC_MS_2586 | Pavlowskaya | sativa | WILD | UKR | 2022 | 4x | assumed | |
| EUC_MS_2587 | Lus-3780 | sativa | WILD | FRA | 2022 | 4x | assumed | |
| EUC_MS_2588 | Sapko | sativa | CULTIVATED | HUN | 2022 | 4x | assumed | |
| EUC_MS_2589 | Lachaka | sativa | WILD | IND | 2022 | 4x | assumed | |
| EUC_MS_259 | alforex6 | sativa | CULTIVATED | USA | 2022 | 4x | assumed | |
| EUC_MS_2590 | Rizga | sativa | WILD | IND | 2022 | 4x | assumed | |
| EUC_MS_2591 | NO25 | sativa | WILD | PAK | 2022 | 4x | assumed | |
| EUC_MS_2592 | SA6741 | sativa | WILD | IRN | 2022 | 4x | assumed | |
| EUC_MS_2593 | PI267932 | sativa | WILD | PAK | 2022 | 4x | assumed | |
| EUC_MS_2594 | Batinah | sativa | WILD | OMN | 2022 | 4x | assumed | |
| EUC_MS_2595 | Hasawi | sativa | WILD | SAU | 2022 | 4x | assumed | |
| EUC_MS_2596 | LPIII | sativa | CULTIVATED | POL | 2022 | 4x | assumed | |
| EUC_MS_2597 | Totana | sativa | CULTIVATED | ESP | 2022 | 4x | assumed | |
| EUC_MS_2598 | MSP0003 | sativa | LANDRACE | ITA | 2022 | 4x | assumed | |
| EUC_MS_2599 | MSP0004 | sativa | LANDRACE | ITA | 2022 | 4x | assumed | |
| EUC_MS_260 | alforex8 | sativa | CULTIVATED | USA | 2022 | 4x | assumed | |
| EUC_MS_2600 | MSP0008 | sativa | LANDRACE | ITA | 2022 | 4x | assumed | |
| EUC_MS_2601 | MSP0010 | sativa | LANDRACE | ITA | 2022 | 4x | assumed | |
| EUC_MS_2602 | MSP0011 | sativa | LANDRACE | ITA | 2022 | 4x | assumed | |
| EUC_MS_2603 | MSP0012 | sativa | LANDRACE | ITA | 2022 | 4x | assumed | |
| EUC_MS_2604 | MSP0016 | sativa | LANDRACE | ITA | 2022 | 4x | assumed | |
| EUC_MS_2605 | MSP0017 | sativa | LANDRACE | ITA | 2022 | 4x | assumed | |
| EUC_MS_2606 | MSP0018 | sativa | LANDRACE | ITA | 2022 | 4x | assumed | |
| EUC_MS_2607 | MSP0019 | sativa | LANDRACE | ITA | 2022 | 4x | assumed | |
| EUC_MS_2608 | MSP0025 | sativa | LANDRACE | ITA | 2022 | 4x | assumed | |
| EUC_MS_261 | alforex9 | sativa | CULTIVATED | USA | 2022 | 4x | assumed | |
| EUC_MS_262 | alforex10 | sativa | CULTIVATED | USA | 2022 | 4x | assumed | |
| EUC_MS_263 | alforex11 | sativa | CULTIVATED | USA | 2022 | 4x | assumed | |
| EUC_MS_264 | alforex12 | sativa | CULTIVATED | USA | 2022 | 4x | assumed | |

| code | name | taxon | status | country | batch | ploidy | ploidy_sorce | passportID |
|---|---|---|---|---|---|---|---|---|
| EUC_MS_265 | alforex13 | sativa | CULTIVATED | USA | 2022 | 4x | assumed | |
| EUC_MS_266 | alforex14 | sativa | CULTIVATED | USA | 2022 | 4x | assumed | |
| EUC_MS_267 | alforex20 | sativa | CULTIVATED | USA | 2022 | 4x | assumed | |
| EUC_MS_268 | alforex23 | sativa | CULTIVATED | USA | 2022 | 4x | assumed | |
| EUC_MS_269 | alforex15 | sativa | CULTIVATED | USA | 2022 | 4x | assumed | |
| EUC_MS_270 | alforex18 | sativa | CULTIVATED | USA | 2022 | 4x | assumed | |
| EUC_MS_271 | alforex19 | sativa | CULTIVATED | USA | 2022 | 4x | assumed | |
| EUC_MS_272 | alforex17 | sativa | CULTIVATED | USA | 2022 | 4x | assumed | |
| EUC_MS_273 | alforex21 | sativa | CULTIVATED | USA | 2022 | 4x | assumed | |
| EUC_MS_274 | alforex22 | sativa | CULTIVATED | USA | 2022 | 4x | assumed | |
| EUC_MS_275 | alforex16 | sativa | CULTIVATED | USA | 2022 | 4x | assumed | |
| EUC_MS_276 | alforex24 | sativa | CULTIVATED | USA | 2022 | 4x | assumed | |
| EUC_MS_277 | alforex25 | sativa | CULTIVATED | USA | 2022 | 4x | assumed | |
| EUC_MS_278 | alforex26 | sativa | CULTIVATED | USA | 2022 | 4x | assumed | |
| EUC_MS_279 | Euver | sativa | CULTIVATED | FRA | 2022 | 4x | assumed | |
| EUC_MS_280 | Plato | sativa | CULTIVATED | DEU | 2022 | 4x | assumed | |
| EUC_MS_281 | Verko | sativa | CULTIVATED | DEU | 2022 | 4x | assumed | |
| EUC_MS_282 | Fiesta | sativa | CULTIVATED | DEU | 2022 | 4x | assumed | |
| EUC_MS_283 | Fee | sativa | CULTIVATED | DEU | 2022 | 4x | assumed | |
| EUC_MS_284 | Shanglong | sativa | CULTIVATED | CHN | 2022 | 4x | assumed | |
| EUC_MS_285 | Gannong 3 | sativa | CULTIVATED | CHN | 2022 | 4x | assumed | |
| EUC_MS_286 | Longdong | sativa | CULTIVATED | CHN | 2022 | 4x | assumed | |
| EUC_MS_287 | Aohan | sativa | CULTIVATED | CHN | 2022 | 4x | assumed | |
| EUC_MS_288 | Xinjiang | sativa | CULTIVATED | CHN | 2022 | 4x | assumed | |
| EUC_MS_289 | Shawan | sativa | CULTIVATED | CHN | 2022 | 4x | assumed | |
| EUC_MS_290 | Bauding | sativa | CULTIVATED | CHN | 2022 | 4x | assumed | |
| EUC_MS_291 | Qingyang | sativa | CULTIVATED | CHN | 2022 | 4x | assumed | |
| EUC_MS_292 | Caoyuan2 | sativa | CULTIVATED | CHN | 2022 | 4x | assumed | |
| EUC_MS_293 | Daye2 | sativa | CULTIVATED | CHN | 2022 | 4x | assumed | |
| EUC_MS_294 | Gannong9 | sativa | CULTIVATED | CHN | 2022 | 4x | assumed | |
| EUC_MS_295 | Gongnong1 | sativa | CULTIVATED | CHN | 2022 | 4x | assumed | |
| EUC_MS_296 | Zhongmu1 | sativa | CULTIVATED | CHN | 2022 | 4x | assumed | |
| EUC_MS_297 | Zhonglan2 | sativa | CULTIVATED | CHN | 2022 | 4x | assumed | |
| EUC_MS_298 | Gannong3 | sativa | CULTIVATED | CHN | 2022 | 4x | assumed | |
| EUC_MS_299 | Longmu803 | sativa | CULTIVATED | CHN | 2022 | 4x | assumed | |

| code | name | taxon | status | country | batch | ploidy | ploidy_sorce | passportID |
|---|---|---|---|---|---|---|---|---|
| EUC_MS_300 | Gold queen | sativa | CULTIVATED | CHN | 2022 | 4x | assumed | |
| EUC_MS_301 | Estanzuela Crioula | sativa | CULTIVATED | URY | 2022 | 4x | assumed | |
| EUC_MS_302 | Estanzuela ChanÃ¡ | sativa | CULTIVATED | URY | 2022 | 4x | assumed | |
| EUC_MS_303 | Pastora | sativa | CULTIVATED | ARG | 2022 | 4x | assumed | |
| EUC_MS_304 | ProINTA Patricia | sativa | CULTIVATED | ARG | 2022 | 4x | assumed | |
| EUC_MS_305 | Verzy | sativa | CULTIVATED | ARG | 2022 | 4x | assumed | |
| EUC_MS_306 | ProINTA LujÃ¡n | sativa | CULTIVATED | ARG | 2022 | 4x | assumed | |
| EUC_MS_307 | Taba | sativa | CULTIVATED | ARG | 2022 | 4x | assumed | |
| EUC_MS_308 | Magna 790 | sativa | CULTIVATED | ARG | 2022 | 4x | assumed | |
| EUC_MS_309 | Bar Pal 145 | sativa | CULTIVATED | ARG | 2022 | 4x | assumed | |
| EUC_MS_310 | Magna 601 | sativa | CULTIVATED | ARG | 2022 | 4x | assumed | |
| EUC_MS_311 | PulmarÃ PV INTA | sativa | CULTIVATED | ARG | 2022 | 4x | assumed | |
| EUC_MS_312 | ACA 605 | sativa | CULTIVATED | ARG | 2022 | 4x | assumed | |
| EUC_MS_313 | Mara | sativa | CULTIVATED | ARG | 2022 | 4x | assumed | |
| EUC_MS_314 | Opal | sativa | CULTIVATED | FRA | 2022 | 4x | assumed | |
| EUC_MS_315 | Coral | sativa | CULTIVATED | FRA | 2022 | 4x | assumed | |
| EUC_MS_316 | Koalf 3/96 | sativa | CULTIVATED | HUN | 2022 | 4x | assumed | |
| EUC_MS_317 | Esterel | sativa | CULTIVATED | FRA | 2022 | 4x | assumed | |
| EUC_MS_318 | Marina | sativa | CULTIVATED | FRA | 2022 | 4x | assumed | |
| EUC_MS_319 | Midi | sativa | CULTIVATED | FRA | 2022 | 4x | assumed | |
| EUC_MS_320 | Recor | sativa | CULTIVATED | FRA | 2022 | 4x | assumed | |
| EUC_MS_321 | Lifeuil | sativa | CULTIVATED | FRA | 2022 | 4x | assumed | |
| EUC_MS_322 | AC Blue Jay | sativa | CULTIVATED | CAN | 2022 | 4x | assumed | |
| EUC_MS_323 | Koalf 2/96 | sativa | CULTIVATED | HUN | 2022 | 4x | assumed | |
| EUC_MS_324 | Archer | sativa | CULTIVATED | USA | 2022 | 4x | assumed | |
| EUC_MS_325 | Mediterranea | sativa | LANDRACE | ESP | 2022 | 4x | assumed | |
| EUC_MS_326 | Natsuwakaba | sativa | CULTIVATED | JPN | 2022 | 4x | assumed | |
| EUC_MS_327 | Crioula | sativa | CULTIVATED | BRA | 2022 | 4x | assumed | |
| EUC_MS_328 | Ruro | sativa | CULTIVATED | FRA | 2022 | 4x | assumed | |
| EUC_MS_329 | Cinna | sativa | CULTIVATED | FRA | 2022 | 4x | assumed | |
| EUC_MS_330 | Rival | sativa | CULTIVATED | FRA | 2022 | 4x | assumed | |
| EUC_MS_331 | Capri | sativa | CULTIVATED | FRA | 2022 | 4x | assumed | |
| EUC_MS_332 | Kara | sativa | CULTIVATED | FRA | 2022 | 4x | assumed | |
| EUC_MS_333 | Bella | sativa | CULTIVATED | FRA | 2022 | 4x | assumed | |
| EUC_MS_334 | Concorde | sativa | CULTIVATED | FRA | 2022 | 4x | assumed | |

| code | name | taxon | status | country | batch | ploidy | ploidy_sorce | passportID |
|---|---|---|---|---|---|---|---|---|
| EUC_MS_335 | Gemini | sativa | CULTIVATED | FRA | 2022 | 4x | assumed | |
| EUC_MS_336 | Pecy | sativa | CULTIVATED | FRA | 2022 | 4x | assumed | |
| EUC_MS_337 | Tango | sativa | CULTIVATED | FRA | 2022 | 4x | assumed | |
| EUC_MS_338 | 5246 | sativa | CULTIVATED | USA | 2022 | 4x | assumed | |
| EUC_MS_339 | Daisy | sativa | CULTIVATED | FRA | 2022 | 4x | assumed | |
| EUC_MS_340 | Aubigny | sativa | CULTIVATED | FRA | 2022 | 4x | assumed | |
| EUC_MS_341 | Marshal | sativa | CULTIVATED | USA | 2022 | 4x | assumed | |
| EUC_MS_342 | Resis | sativa | CULTIVATED | DNK | 2022 | 4x | assumed | |
| EUC_MS_343 | Fundulea652 | sativa | CULTIVATED | ROU | 2022 | 4x | assumed | |
| EUC_MS_344 | Adonis | sativa | CULTIVATED | ROU | 2022 | 4x | assumed | |
| EUC_MS_345 | Tula | sativa | CULTIVATED | POL | 2022 | 4x | assumed | |
| EUC_MS_346 | Franken Neu | sativa | CULTIVATED | DEU | 2022 | 4x | assumed | |
| EUC_MS_347 | Fauna | sativa | CULTIVATED | DEU | 2022 | 4x | assumed | |
| EUC_MS_348 | Filla | sativa | CULTIVATED | DEU | 2022 | 4x | assumed | |
| EUC_MS_349 | Fraver | sativa | CULTIVATED | DEU | 2022 | 4x | assumed | |
| EUC_MS_350 | KÃ¶rÃ¶s 1 | sativa | CULTIVATED | HUN | 2022 | 4x | assumed | |
| EUC_MS_351 | Uj Marathon | sativa | CULTIVATED | HUN | 2022 | 4x | assumed | |
| EUC_MS_352 | Irisz | sativa | CULTIVATED | HUN | 2022 | 4x | assumed | |
| EUC_MS_353 | Vela | sativa | CULTIVATED | POL | 2022 | 4x | assumed | |
| EUC_MS_354 | Kayserie | sativa | LANDRACE | TUR | 2022 | 4x | assumed | |
| EUC_MS_355 | Chaironia | sativa | CULTIVATED | GRC | 2022 | 4x | assumed | |
| EUC_MS_356 | Yliki | sativa | CULTIVATED | GRC | 2022 | 4x | assumed | |
| EUC_MS_357 | Polder | sativa | CULTIVATED | FRA | 2022 | 4x | assumed | FR001-6226 |
| EUC_MS_358 | Verneuil | sativa | CULTIVATED | FRA | 2022 | 4x | assumed | FR001-6227 |
| EUC_MS_359 | Derby | sativa | CULTIVATED | FRA | 2022 | 4x | assumed | |
| EUC_MS_360 | Janu | sativa | CULTIVATED | FRA | 2022 | 4x | assumed | |
| EUC_MS_361 | Alpha | sativa | CULTIVATED | FRA | 2022 | 4x | assumed | |
| EUC_MS_362 | Andela | sativa | CULTIVATED | FRA | 2022 | 4x | assumed | |
| EUC_MS_363 | Alegro | sativa | CULTIVATED | FRA | 2022 | 4x | assumed | |
| EUC_MS_364 | Livia | sativa | CULTIVATED | FRA | 2022 | 4x | assumed | |
| EUC_MS_365 | Segala | sativa | CULTIVATED | FRA | 2022 | 4x | assumed | |
| EUC_MS_366 | La Torre | sativa | CULTIVATED | ITA | 2022 | 4x | assumed | |
| EUC_MS_367 | POC591 | sativa | CULTIVATED | POL | 2022 | 4x | assumed | |
| EUC_MS_368 | Medoc | sativa | CULTIVATED | FRA | 2022 | 4x | assumed | |
| EUC_MS_369 | Tampico | sativa | CULTIVATED | USA | 2022 | 4x | assumed | |

| code | name | taxon | status | country | batch | ploidy | ploidy_sorce | passportID |
|---|---|---|---|---|---|---|---|---|
| EUC_MS_370 | Mercedes | sativa | CULTIVATED | FRA | 2022 | 4x | assumed | |
| EUC_MS_371 | Erecta | sativa | CULTIVATED | HUN | 2022 | 4x | assumed | |
| EUC_MS_372 | Szapko | sativa | CULTIVATED | HUN | 2022 | 4x | assumed | |
| EUC_MS_373 | Topaz | sativa | CULTIVATED | ROU | 2022 | 4x | assumed | |
| EUC_MS_374 | Sigma | sativa | CULTIVATED | ROU | 2022 | 4x | assumed | |
| EUC_MS_375 | Kometa | sativa | CULTIVATED | POL | 2022 | 4x | assumed | |
| EUC_MS_376 | Magnat | sativa | CULTIVATED | ROU | 2022 | 4x | assumed | |
| EUC_MS_377 | Selena | sativa | CULTIVATED | ROU | 2022 | 4x | assumed | |
| EUC_MS_378 | Viking | sativa | CULTIVATED | ROU | 2022 | 4x | assumed | |
| EUC_MS_379 | Fleetwood | sativa | CULTIVATED | DEU | 2022 | 4x | assumed | |
| EUC_MS_380 | Catera | sativa | CULTIVATED | DEU | 2022 | 4x | assumed | |
| EUC_MS_381 | Planet | sativa | CULTIVATED | DEU | 2022 | 4x | assumed | |
| EUC_MS_382 | Oro | sativa | CULTIVATED | FRA | 2022 | 4x | assumed | |
| EUC_MS_383 | Ranger | sativa | CULTIVATED | USA | 2022 | 4x | assumed | |
| EUC_MS_384 | GalilÃ©e | sativa | CULTIVATED | ISR | 2022 | 4x | assumed | |
| EUC_MS_385 | Fina | sativa | CULTIVATED | DEU | 2022 | 4x | assumed | |
| EUC_MS_386 | Prot2 | sativa | CULTIVATED | FRA | 2022 | 4x | assumed | |
| EUC_MS_387 | Miechowska | sativa | CULTIVATED | POL | 2022 | 4x | assumed | |
| EUC_MS_388 | Maremmana | sativa | CULTIVATED | ITA | 2022 | 4x | assumed | |
| EUC_MS_389 | Plauresa | sativa | CULTIVATED | DEU | 2022 | 4x | assumed | |
| EUC_MS_390 | Triumph | sativa | CULTIVATED | NA | 2022 | 4x | assumed | |
| EUC_MS_391 | Alfarez | sativa | CULTIVATED | HUN | 2022 | 4x | assumed | |
| EUC_MS_392 | Ampurdan | sativa | CULTIVATED | ESP | 2022 | 4x | assumed | |
| EUC_MS_393 | Wehroawerhildebr | sativa | CULTIVATED | DEU | 2022 | 4x | assumed | |
| EUC_MS_394 | Eynsford | sativa | CULTIVATED | GBR | 2022 | 4x | assumed | |
| EUC_MS_395 | Etoile du Nord | sativa | CULTIVATED | FRA | 2022 | 4x | assumed | FR001-6228 |
| EUC_MS_396 | Williamsburg | sativa | CULTIVATED | USA | 2022 | 4x | assumed | |
| EUC_MS_397 | Talent | sativa | CULTIVATED | USA | 2022 | 4x | assumed | |
| EUC_MS_398 | Jersey | sativa | CULTIVATED | FRA | 2022 | 4x | assumed | |
| EUC_MS_399 | Emeral | sativa | CULTIVATED | FRA | 2022 | 4x | assumed | |
| EUC_MS_400 | Miral | sativa | CULTIVATED | FRA | 2022 | 4x | assumed | |
| P01_EUC_MS_1018 | NA | sativa | CULTIVATED | NA | 2022 | 4x | assumed | |
| P01_EUC_MS_1019 | NA | sativa | CULTIVATED | NA | 2022 | 4x | assumed | |
| P01_EUC_MS_1020 | NA | sativa | CULTIVATED | NA | 2022 | 4x | assumed | |
| P01_EUC_MS_1021 | NA | sativa | CULTIVATED | NA | 2022 | 4x | assumed | |

| code | name | taxon | status | country | batch | ploidy | ploidy_sorce | passportID |
|---|---|---|---|---|---|---|---|---|
| P01_EUC_MS_1022 | NA | sativa | CULTIVATED | NA | 2022 | 4x | assumed | |
| P01_EUC_MS_1023 | NA | sativa | CULTIVATED | NA | 2022 | 4x | assumed | |
| P01_EUC_MS_1024 | NA | sativa | CULTIVATED | NA | 2022 | 4x | assumed | |
| P01_EUC_MS_1025 | NA | sativa | CULTIVATED | NA | 2022 | 4x | assumed | |
| P01_EUC_MS_1034 | NA | sativa | CULTIVATED | NA | 2022 | 4x | assumed | |
| P03_EUC_MS_1055 | NA | sativa | CULTIVATED | NA | 2022 | 4x | assumed | |
| P04_EUC_MS_1017 | SARDI-1 | sativa | CULTIVATED | NA | 2022 | 4x | assumed | |
| P04_EUC_MS_1018 | SARDI-2 | sativa | CULTIVATED | NA | 2022 | 4x | assumed | |
| P04_EUC_MS_1019 | CTA018 | sativa | CULTIVATED | NA | 2022 | 4x | assumed | |
| P04_EUC_MS_1020 | CTA018-Yellow | sativa | CULTIVATED | NA | 2022 | 4x | assumed | |
| P04_EUC_MS_1021 | SARDI-3 | sativa | CULTIVATED | NA | 2022 | 4x | assumed | |
| P04_EUC_MS_1022 | SARDI-4 | sativa | CULTIVATED | NA | 2022 | 4x | assumed | |
| P04_EUC_MS_1023 | SARDI-5 | sativa | CULTIVATED | NA | 2022 | 4x | assumed | |
| P04_EUC_MS_1024 | APG84837 | sativa | CULTIVATED | NA | 2022 | 4x | assumed | |
| P04_EUC_MS_1033 | Msat16PX1 | sativa | CULTIVATED | NA | 2022 | 4x | assumed | |
| P04_EUC_MS_1034 | Hunter River | sativa | CULTIVATED | NA | 2022 | 4x | assumed | |
| P04_EUC_MS_1035 | Hunterfield | sativa | CULTIVATED | NA | 2022 | 4x | assumed | |
| P04_EUC_MS_1036 | SARDI-7 | sativa | CULTIVATED | NA | 2022 | 4x | assumed | |
| P04_EUC_MS_1037 | SARDI-8 | sativa | CULTIVATED | NA | 2022 | 4x | assumed | |
| P04_EUC_MS_1038 | SARDI-9 | sativa | CULTIVATED | NA | 2022 | 4x | assumed | |
| P04_EUC_MS_1039 | SARDI-10 | sativa | CULTIVATED | NA | 2022 | 4x | assumed | |
| P04_EUC_MS_1040 | SARDI-11 | sativa | CULTIVATED | NA | 2022 | 4x | assumed | |
| P04_EUC_MS_1057 | Sequel | sativa | CULTIVATED | NA | 2022 | 4x | assumed | |
| P04_EUC_MS_1058 | Siriver | sativa | CULTIVATED | NA | 2022 | 4x | assumed | |
| P04_EUC_MS_1059 | Stamina 5 | sativa | CULTIVATED | NA | 2022 | 4x | assumed | |
| P04_EUC_MS_1060 | SARDI-14 | sativa | CULTIVATED | NA | 2022 | 4x | assumed | |
| P04_EUC_MS_1061 | Titan 7 | sativa | CULTIVATED | NA | 2022 | 4x | assumed | |
| P04_EUC_MS_1062 | Alta Sierra 4 | sativa | CULTIVATED | NA | 2022 | 4x | assumed | |
| P04_EUC_MS_1063 | K267 | sativa | CULTIVATED | NA | 2022 | 4x | assumed | |
| P04_EUC_MS_1064 | Pegasis | sativa | CULTIVATED | NA | 2022 | 4x | assumed | |
| P06_EUC_MS_1026 | NA | sativa | CULTIVATED | NA | 2022 | 4x | assumed | |
| P06_EUC_MS_1027 | NA | sativa | CULTIVATED | NA | 2022 | 4x | assumed | |
| P06_EUC_MS_1028 | NA | sativa | CULTIVATED | NA | 2022 | 4x | assumed | |
| P06_EUC_MS_1029 | NA | sativa | CULTIVATED | NA | 2022 | 4x | assumed | |
| P06_EUC_MS_1030 | NA | sativa | CULTIVATED | NA | 2022 | 4x | assumed | |

| code | name | taxon | status | country | batch | ploidy | ploidy_sorce | passportID |
|---|---|---|---|---|---|---|---|---|
| P06_EUC_MS_1031 | NA | sativa | CULTIVATED | NA | 2022 | 4x | assumed | |
| P06_EUC_MS_1032 | NA | sativa | CULTIVATED | NA | 2022 | 4x | assumed | |
| P06_EUC_MS_1033 | NA | sativa | CULTIVATED | NA | 2022 | 4x | assumed | |
| P08_EUC_MS_1025 | APG 44772 | sativa | CULTIVATED | NA | 2022 | 4x | assumed | |
| P08_EUC_MS_1026 | Aquarius | sativa | CULTIVATED | NA | 2022 | 4x | assumed | |
| P08_EUC_MS_1027 | CTA003 | sativa | CULTIVATED | NA | 2022 | 4x | assumed | |
| P08_EUC_MS_1028 | CTA016 | sativa | CULTIVATED | NA | 2022 | 4x | assumed | |
| P08_EUC_MS_1029 | CTA017 | sativa | CULTIVATED | NA | 2022 | 4x | assumed | |
| P08_EUC_MS_1030 | Eureka | sativa | CULTIVATED | NA | 2022 | 4x | assumed | |
| P08_EUC_MS_1031 | Genesis | sativa | CULTIVATED | NA | 2022 | 4x | assumed | |
| P08_EUC_MS_1032 | SARDI-6 | sativa | CULTIVATED | NA | 2022 | 4x | assumed | |
| P08_EUC_MS_1041 | SARDI-12 | sativa | CULTIVATED | NA | 2022 | 4x | assumed | |
| P08_EUC_MS_1042 | SARDI-13 | sativa | CULTIVATED | NA | 2022 | 4x | assumed | |
| P08_EUC_MS_1043 | ML99 | sativa | CULTIVATED | NA | 2022 | 4x | assumed | |
| P08_EUC_MS_1044 | SARDI Ten | sativa | CULTIVATED | NA | 2022 | 4x | assumed | |
| P08_EUC_MS_1045 | SARDI 10 Series 2 | sativa | CULTIVATED | NA | 2022 | 4x | assumed | |
| P08_EUC_MS_1046 | SARDI 7 Series 2 | sativa | CULTIVATED | NA | 2022 | 4x | assumed | |
| P08_EUC_MS_1047 | SARDI Five | sativa | CULTIVATED | NA | 2022 | 4x | assumed | |
| P08_EUC_MS_1048 | SARDI Grazer | sativa | CULTIVATED | NA | 2022 | 4x | assumed | |
| P09_EUC_MS_1065 | SARDI-23 | sativa | CULTIVATED | NA | 2022 | 4x | assumed | |
| P09_EUC_MS_1066 | SARDI-24 | sativa | CULTIVATED | NA | 2022 | 4x | assumed | |
| P09_EUC_MS_1067 | Comete | sativa | CULTIVATED | FRA | 2022 | 4x | assumed | |
| P10_EUC_MS_1049 | SARDI-15 | sativa | CULTIVATED | NA | 2022 | 4x | assumed | |
| P10_EUC_MS_1050 | SARDI-16 | sativa | CULTIVATED | NA | 2022 | 4x | assumed | |
| P10_EUC_MS_1051 | SARDI-17 | sativa | CULTIVATED | NA | 2022 | 4x | assumed | |
| P10_EUC_MS_1052 | SARDI-18 | sativa | CULTIVATED | NA | 2022 | 4x | assumed | |
| P10_EUC_MS_1053 | SARDI-19 | sativa | CULTIVATED | NA | 2022 | 4x | assumed | |
| P10_EUC_MS_1054 | SARDI-20 | sativa | CULTIVATED | NA | 2022 | 4x | assumed | |
| P10_EUC_MS_1055 | SARDI-21 | sativa | CULTIVATED | NA | 2022 | 4x | assumed | |
| P10_EUC_MS_1056 | SARDI-22 | sativa | CULTIVATED | NA | 2022 | 4x | assumed | |

**Supplementary Table 12 | Per-accession missing data rate, with accessions excluded (>5%) flagged.** Original accession names and corresponding passeport IDs are provided in **Supplementary Table 11**.

| code | missing_rate | excluded | taxon | batch |
| --- | --- | --- | --- | --- |
| ENV_2025_06_0057 | 1 | TRUE | sativa | 2025 |
| ENV_2025_04_0208 | 1 | TRUE | falcata | 2025 |
| ENV_2025_04_0440 | 1 | TRUE | falcata | 2025 |
| ENV_2025_04_0441 | 1 | TRUE | sativa | 2025 |
| ENV_2025_04_0443 | 1 | TRUE | sativa | 2025 |
| ENV_2025_04_0444 | 1 | TRUE | sativa | 2025 |
| ENV_2025_04_0445 | 1 | TRUE | caerulea | 2025 |
| ENV_2025_04_0446 | 1 | TRUE | varia | 2025 |
| ENV_2025_04_0447 | 1 | TRUE | caerulea | 2025 |
| ENV_2025_04_0448 | 1 | TRUE | varia | 2025 |
| ENV_2025_04_0607 | 1 | TRUE | sativa | 2025 |
| ENV_2025_04_0611 | 1 | TRUE | sativa | 2025 |
| ENV_2025_04_0797 | 1 | TRUE | sativa | 2025 |
| ENV_2025_04_0798 | 1 | TRUE | sativa | 2025 |
| EUC_MS_008 | 1 | TRUE | sativa | 2022 |
| EUC_MS_084 | 1 | TRUE | sativa | 2022 |
| EUC_MS_152 | 1 | TRUE | sativa | 2022 |
| EUC_MS_252 | 1 | TRUE | sativa | 2022 |
| EUC_MS_346 | 1 | TRUE | sativa | 2022 |
| EUC_MS_362 | 1 | TRUE | sativa | 2022 |
| EUC_MS_376 | 1 | TRUE | sativa | 2022 |
| EUC_MS_385 | 1 | TRUE | sativa | 2022 |
| EUC_MS_0015 | 1 | TRUE | sativa | 2022 |
| EUC_MS_0353 | 1 | TRUE | sativa | 2022 |
| EUC_MS_0379 | 1 | TRUE | sativa | 2022 |
| EUC_MS_353 | 1 | TRUE | sativa | 2022 |
| ENV_2025_03_0553 | 0.999944214 | TRUE | sativa | 2025 |
| ENV_2025_03_0073 | 0.999687598 | TRUE | falcata | 2025 |
| EUC_MS_056 | 0.998861963 | TRUE | sativa | 2022 |
| ENV_2025_03_0162 | 0.991632079 | TRUE | sativa | 2025 |
| ENV_2025_03_0127 | 0.973546213 | TRUE | sativa | 2025 |
| ENV_2025_04_0455 | 0.953675191 | TRUE | sativa | 2025 |
| EUC_MS_015 | 0.915383585 | TRUE | sativa | 2022 |
| ENV_2025_04_0125 | 0.908231803 | TRUE | falcata | 2025 |
| EUC_MS_110 | 0.827274959 | TRUE | sativa | 2022 |
| ENV_2025_04_0280 | 0.803811309 | TRUE | varia | 2025 |
| ENV_2025_04_0384 | 0.786227518 | TRUE | caerulea | 2025 |
| ENV_2025_04_0647 | 0.670549382 | TRUE | falcata | 2025 |
| EUC_MS_126 | 0.597346811 | TRUE | sativa | 2022 |
| ENV_2025_04_0572 | 0.585966439 | TRUE | NA | 2025 |
| EUC_MS_122 | 0.579740706 | TRUE | sativa | 2022 |
| EUC_MS_0063 | 0.578602669 | TRUE | sativa | 2022 |
| ENV_2025_04_0435 | 0.545778105 | TRUE | falcata | 2025 |
| EUC_MS_271 | 0.544238408 | TRUE | sativa | 2022 |
| ENV_2025_04_0835 | 0.534910965 | TRUE | varia | 2025 |
| ENV_2025_04_0830 | 0.522191726 | TRUE | varia | 2025 |

| code | missing_rate | excluded | taxon | batch |
|---|---|---|---|---|
| EUC_MS_1029 | 0.514738698 | TRUE | sativa | 2022 |
| P08_EUC_MS_1029 | 0.514738698 | TRUE | sativa | 2022 |
| EUC_MS_1028 | 0.514415138 | TRUE | sativa | 2022 |
| P08_EUC_MS_1028 | 0.514415138 | TRUE | sativa | 2022 |
| EUC_MS_118 | 0.46526755 | TRUE | sativa | 2022 |
| ENV_2025_04_0825 | 0.44047619 | TRUE | falcata | 2025 |
| EUC_MS_133 | 0.439427411 | TRUE | sativa | 2022 |
| ENV_2025_04_0646 | 0.438088544 | TRUE | falcata | 2025 |
| ENV_2025_04_0062 | 0.406547061 | TRUE | falcata | 2025 |
| ENV_2025_04_0060 | 0.392410854 | TRUE | varia | 2025 |
| ENV_2025_04_0063 | 0.3871558 | TRUE | sativa | 2025 |
| EUC_MS_064 | 0.342459946 | TRUE | sativa | 2022 |
| ENV_2025_04_0153 | 0.339257821 | TRUE | sativa | 2025 |
| EUC_MS_257 | 0.32988575 | TRUE | sativa | 2022 |
| ENV_2025_04_0061 | 0.317925202 | TRUE | sativa | 2025 |
| EUC_MS_013 | 0.3007096 | TRUE | sativa | 2022 |
| EUC_MS_382 | 0.296291338 | TRUE | sativa | 2022 |
| EUC_MS_1025 | 0.288347391 | TRUE | sativa | 2022 |
| P08_EUC_MS_1025 | 0.288347391 | TRUE | sativa | 2022 |
| ENV_2025_04_0059 | 0.256337305 | TRUE | sativa | 2025 |
| ENV_2025_04_0439 | 0.245860669 | TRUE | caerulea | 2025 |
| ENV_2025_04_0479 | 0.239322533 | TRUE | sativa | 2025 |
| ENV_2025_04_0693 | 0.23885393 | TRUE | sativa | 2025 |
| ENV_2025_04_0058 | 0.225855759 | TRUE | sativa | 2025 |
| ENV_2025_04_0057 | 0.204088008 | TRUE | sativa | 2025 |
| ENV_2025_03_0042 | 0.196601508 | TRUE | sativa | 2025 |
| ENV_2025_04_0750 | 0.191558442 | TRUE | falcata | 2025 |
| EUC_MS_213 | 0.190967108 | TRUE | sativa | 2022 |
| EUC_MS_2227 | 0.177556121 | TRUE | sativa | 2022 |
| ENV_2025_04_0264 | 0.174164324 | TRUE | falcata | 2025 |
| EUC_MS_377 | 0.165472843 | TRUE | sativa | 2022 |
| EUC_MS_312 | 0.149819253 | TRUE | sativa | 2022 |
| ENV_2025_04_0482 | 0.135683045 | TRUE | sativa | 2025 |
| P01_EUC_MS_1020 | 0.13445575 | TRUE | sativa | 2022 |
| ENV_2025_04_0487 | 0.130573035 | TRUE | sativa | 2025 |
| EUC_MS_104 | 0.128151917 | TRUE | sativa | 2022 |
| ENV_2025_03_0381 | 0.127839514 | TRUE | falcata | 2025 |
| ENV_2025_04_0682 | 0.123856384 | TRUE | sativa | 2025 |
| ENV_2025_03_0359 | 0.117853796 | TRUE | falcata | 2025 |
| ENV_2025_04_0677 | 0.11449547 | TRUE | sativa | 2025 |
| ENV_2025_04_0689 | 0.114127282 | TRUE | sativa | 2025 |
| ENV_2025_04_0692 | 0.113982238 | TRUE | falcata | 2025 |
| ENV_2025_03_0358 | 0.113268175 | TRUE | falcata | 2025 |
| ENV_2025_04_0648 | 0.109329674 | TRUE | varia | 2025 |
| ENV_2025_03_0380 | 0.10926273 | TRUE | falcata | 2025 |
| ENV_2025_04_0481 | 0.10878297 | TRUE | sativa | 2025 |
| EUC_MS_309 | 0.108336681 | TRUE | sativa | 2022 |
| ENV_2025_03_0356 | 0.107299058 | TRUE | falcata | 2025 |
| ENV_2025_04_0485 | 0.106216807 | TRUE | sativa | 2025 |
| ENV_2025_03_0382 | 0.105737046 | TRUE | falcata | 2025 |

| code | missing_rate | excluded | taxon | batch |
|---|---|---|---|---|
| ENV_2025_04_0483 | 0.104956041 | TRUE | sativa | 2025 |
| ENV_2025_04_0450 | 0.103115098 | TRUE | falcata | 2025 |
| ENV_2025_04_0452 | 0.102523765 | TRUE | caerulea | 2025 |
| ENV_2025_04_0686 | 0.101921275 | TRUE | caerulea | 2025 |
| EUC_MS_1022 | 0.101798545 | TRUE | sativa | 2022 |
| P04_EUC_MS_1022 | 0.101798545 | TRUE | sativa | 2022 |
| ENV_2025_04_0399 | 0.098551792 | TRUE | falcata | 2025 |
| ENV_2025_04_0675 | 0.096800107 | TRUE | varia | 2025 |
| ENV_2025_04_0438 | 0.096543491 | TRUE | caerulea | 2025 |
| ENV_2025_03_0355 | 0.096420761 | TRUE | falcata | 2025 |
| ENV_2025_03_0357 | 0.093452939 | TRUE | falcata | 2025 |
| ENV_2025_03_0360 | 0.092337216 | TRUE | falcata | 2025 |
| ENV_2025_04_0103 | 0.092303744 | TRUE | falcata | 2025 |
| ENV_2025_04_0396 | 0.091991342 | TRUE | falcata | 2025 |
| ENV_2025_04_0691 | 0.091188022 | TRUE | sativa | 2025 |
| ENV_2025_04_0256 | 0.090172714 | TRUE | falcata | 2025 |
| ENV_2025_04_0492 | 0.089380551 | TRUE | NA | 2025 |
| ENV_2025_04_0213 | 0.089313607 | TRUE | sativa | 2025 |
| ENV_2025_04_0495 | 0.089280136 | TRUE | NA | 2025 |
| ENV_2025_04_0395 | 0.089235507 | TRUE | falcata | 2025 |
| ENV_2025_04_0827 | 0.088331771 | TRUE | falcata | 2025 |
| ENV_2025_04_0514 | 0.086635873 | TRUE | falcata | 2025 |
| ENV_2025_04_0799 | 0.086602401 | TRUE | falcata | 2025 |
| ENV_2025_06_0014 | 0.086435043 | TRUE | sativa | 2025 |
| ENV_2025_06_0001 | 0.083322176 | TRUE | sativa | 2025 |
| ENV_2025_04_0694 | 0.081894051 | TRUE | sativa | 2025 |
| ENV_2025_04_0681 | 0.081481234 | TRUE | varia | 2025 |
| ENV_2025_04_0484 | 0.081269246 | TRUE | sativa | 2025 |
| EUC_MS_1024 | 0.08068907 | TRUE | sativa | 2022 |
| P04_EUC_MS_1024 | 0.08068907 | TRUE | sativa | 2022 |
| ENV_2025_03_0339 | 0.080666756 | TRUE | sativa | 2025 |
| ENV_2025_04_0070 | 0.080599813 | TRUE | falcata | 2025 |
| ENV_2025_04_0449 | 0.080544026 | TRUE | varia | 2025 |
| ENV_2025_03_0257 | 0.079986165 | TRUE | sativa | 2025 |
| P01_EUC_MS_1018 | 0.079852278 | TRUE | sativa | 2022 |
| EUC_MS_207 | 0.079294417 | TRUE | sativa | 2022 |
| ENV_2025_04_0645 | 0.078848128 | TRUE | varia | 2025 |
| ENV_2025_04_0684 | 0.078044807 | TRUE | sativa | 2025 |
| ENV_2025_06_0008 | 0.077977864 | TRUE | sativa | 2025 |
| ENV_2025_04_0674 | 0.076984871 | TRUE | sativa | 2025 |
| ENV_2025_04_0752 | 0.07485384 | TRUE | caerulea | 2025 |
| ENV_2025_04_0685 | 0.074195564 | TRUE | sativa | 2025 |
| ENV_2025_04_0683 | 0.074083992 | TRUE | sativa | 2025 |
| ENV_2025_04_0676 | 0.073381086 | TRUE | sativa | 2025 |
| EUC_MS_0005 | 0.071952961 | TRUE | sativa | 2022 |
| ENV_2025_04_0265 | 0.070435578 | TRUE | caerulea | 2025 |
| ENV_2025_04_0700 | 0.070000446 | TRUE | varia | 2025 |
| ENV_2025_04_0747 | 0.069163654 | TRUE | varia | 2025 |
| ENV_2025_04_0263 | 0.068081403 | TRUE | falcata | 2025 |
| ENV_2025_04_0583 | 0.066865265 | TRUE | sativa | 2025 |

| code | missing_rate | excluded | taxon | batch |
|---|---|---|---|---|
| ENV_2025_04_0269 | 0.065916901 | TRUE | falcata | 2025 |
| ENV_2025_04_0400 | 0.064923908 | TRUE | caerulea | 2025 |
| EUC_MS_098 | 0.06483465 | TRUE | sativa | 2022 |
| ENV_2025_04_0687 | 0.064745392 | TRUE | sativa | 2025 |
| ENV_2025_06_0007 | 0.064555719 | TRUE | sativa | 2025 |
| EUC_MS_379 | 0.064198688 | TRUE | sativa | 2022 |
| ENV_2025_03_0353 | 0.063629669 | TRUE | caerulea | 2025 |
| P01_EUC_MS_1019 | 0.063149909 | TRUE | sativa | 2022 |
| ENV_2025_04_0551 | 0.06298255 | TRUE | sativa | 2025 |
| P01_EUC_MS_1023 | 0.062134601 | TRUE | sativa | 2022 |
| ENV_2025_04_0267 | 0.061877985 | TRUE | NA | 2025 |
| ENV_2025_03_0282 | 0.061866827 | TRUE | sativa | 2025 |
| ENV_2025_03_0384 | 0.060773419 | TRUE | falcata | 2025 |
| ENV_2025_04_0391 | 0.060739947 | TRUE | falcata | 2025 |
| ENV_2025_06_0002 | 0.060438702 | TRUE | sativa | 2025 |
| ENV_2025_03_0074 | 0.0602044 | TRUE | falcata | 2025 |
| ENV_2025_04_0494 | 0.060115143 | TRUE | NA | 2025 |
| ENV_2025_03_0077 | 0.059579596 | TRUE | falcata | 2025 |
| ENV_2025_04_0696 | 0.059088678 | TRUE | sativa | 2025 |
| EUC_MS_1021 | 0.05859776 | TRUE | sativa | 2022 |
| P04_EUC_MS_1021 | 0.05859776 | TRUE | sativa | 2022 |
| ENV_2025_04_0436 | 0.058374615 | TRUE | varia | 2025 |
| EUC_MS_308 | 0.056790289 | TRUE | sativa | 2022 |
| EUC_MS_111 | 0.056042754 | TRUE | sativa | 2022 |
| ENV_2025_04_0393 | 0.055730352 | TRUE | caerulea | 2025 |
| EUC_MS_162 | 0.055105547 | TRUE | sativa | 2022 |
| ENV_2025_06_0047 | 0.054547686 | TRUE | sativa | 2025 |
| ENV_2025_04_0754 | 0.054123711 | TRUE | sativa | 2025 |
| ENV_2025_06_0048 | 0.054045611 | TRUE | sativa | 2025 |
| ENV_2025_04_0546 | 0.054000982 | TRUE | sativa | 2025 |
| EUC_MS_028 | 0.053878252 | TRUE | sativa | 2022 |
| ENV_2025_04_0748 | 0.053510064 | TRUE | sativa | 2025 |
| ENV_2025_04_0033 | 0.053175347 | TRUE | falcata | 2025 |
| ENV_2025_06_0032 | 0.052952202 | TRUE | sativa | 2025 |
| ENV_2025_04_0518 | 0.052784844 | TRUE | falcata | 2025 |
| EUC_MS_034 | 0.052740215 | TRUE | sativa | 2022 |
| P04_EUC_MS_1020 | 0.052226983 | TRUE | sativa | 2022 |
| ENV_2025_04_0539 | 0.051736065 | TRUE | falcata | 2025 |
| ENV_2025_04_0695 | 0.051122417 | TRUE | sativa | 2025 |
| ENV_2025_04_0351 | 0.050609185 | TRUE | falcata | 2025 |
| EUC_MS_310 | 0.050419512 | TRUE | sativa | 2022 |
| P06_EUC_MS_1028 | 0.050307939 | TRUE | sativa | 2022 |
| ENV_2025_04_0641 | 0.049761235 | FALSE | falcata | 2025 |
| ENV_2025_03_0329 | 0.049192217 | FALSE | sativa | 2025 |
| ENV_2025_04_0688 | 0.04905833 | FALSE | sativa | 2025 |
| ENV_2025_04_0300 | 0.048991387 | FALSE | falcata | 2025 |
| EUC_MS_1012 | 0.048745928 | FALSE | sativa | 2022 |
| ENV_2025_04_0705 | 0.04853394 | FALSE | falcata | 2025 |
| ENV_2025_04_0392 | 0.047897978 | FALSE | varia | 2025 |
| ENV_2025_04_0168 | 0.047697148 | FALSE | falcata | 2025 |

| code | missing_rate | excluded | taxon | batch |
|---|---|---|---|---|
| ENV_2025_04_0258 | 0.047540947 | FALSE | varia | 2025 |
| ENV_2025_04_0704 | 0.047451689 | FALSE | falcata | 2025 |
| ENV_2025_04_0252 | 0.047395903 | FALSE | falcata | 2025 |
| ENV_2025_06_0018 | 0.047340117 | FALSE | sativa | 2025 |
| ENV_2025_03_0383 | 0.047295488 | FALSE | falcata | 2025 |
| ENV_2025_04_0379 | 0.04712813 | FALSE | caerulea | 2025 |
| ENV_2025_04_0381 | 0.046983086 | FALSE | varia | 2025 |
| ENV_2025_04_0803 | 0.046023564 | FALSE | sativa | 2025 |
| ENV_2025_04_0707 | 0.045398759 | FALSE | falcata | 2025 |
| P04_EUC_MS_1019 | 0.0451533 | FALSE | sativa | 2022 |
| ENV_2025_04_0333 | 0.044628911 | FALSE | varia | 2025 |
| ENV_2025_06_0015 | 0.044115678 | FALSE | sativa | 2025 |
| ENV_2025_03_0419 | 0.043468559 | FALSE | sativa | 2025 |
| EUC_MS_020 | 0.04342393 | FALSE | sativa | 2022 |
| ENV_2025_04_0543 | 0.042765654 | FALSE | sativa | 2025 |
| ENV_2025_04_0385 | 0.042687553 | FALSE | varia | 2025 |
| ENV_2025_04_0766 | 0.042174321 | FALSE | sativa | 2025 |
| ENV_2025_04_0159 | 0.041359843 | FALSE | sativa | 2025 |
| ENV_2025_04_0550 | 0.041114384 | FALSE | sativa | 2025 |
| ENV_2025_04_0855 | 0.040746195 | FALSE | sativa | 2025 |
| ENV_2025_03_0354 | 0.04056768 | FALSE | caerulea | 2025 |
| ENV_2025_04_0266 | 0.040433793 | FALSE | sativa | 2025 |
| ENV_2025_04_0296 | 0.038882938 | FALSE | falcata | 2025 |
| ENV_2025_04_0753 | 0.038760209 | FALSE | sativa | 2025 |
| ENV_2025_04_0172 | 0.038682108 | FALSE | caerulea | 2025 |
| ENV_2025_04_0575 | 0.038648637 | FALSE | NA | 2025 |
| ENV_2025_04_0437 | 0.038581693 | FALSE | falcata | 2025 |
| ENV_2025_04_0708 | 0.038570536 | FALSE | falcata | 2025 |
| ENV_2025_04_0271 | 0.038358549 | FALSE | caerulea | 2025 |
| ENV_2025_04_0678 | 0.038358549 | FALSE | varia | 2025 |
| ENV_2025_03_0466 | 0.038213505 | FALSE | sativa | 2025 |
| P04_EUC_MS_1018 | 0.038157719 | FALSE | sativa | 2022 |
| ENV_2025_04_0782 | 0.038124247 | FALSE | varia | 2025 |
| EUC_MS_1023 | 0.03791226 | FALSE | sativa | 2022 |
| P04_EUC_MS_1023 | 0.03791226 | FALSE | sativa | 2022 |
| EUC_MS_242 | 0.036595707 | FALSE | sativa | 2022 |
| ENV_2025_04_0698 | 0.036551078 | FALSE | falcata | 2025 |
| ENV_2025_04_0598 | 0.036517606 | FALSE | varia | 2025 |
| ENV_2025_03_0046 | 0.036082474 | FALSE | sativa | 2025 |
| ENV_2025_03_0008 | 0.036004374 | FALSE | sativa | 2025 |
| ENV_2025_04_0337 | 0.035613871 | FALSE | sativa | 2025 |
| ENV_2025_04_0751 | 0.035457669 | FALSE | falcata | 2025 |
| ENV_2025_04_0335 | 0.035446512 | FALSE | falcata | 2025 |
| ENV_2025_03_0034 | 0.03521221 | FALSE | sativa | 2025 |
| ENV_2025_06_0013 | 0.035100638 | FALSE | sativa | 2025 |
| ENV_2025_04_0166 | 0.035044852 | FALSE | falcata | 2025 |
| ENV_2025_04_0496 | 0.034944437 | FALSE | NA | 2025 |
| ENV_2025_06_0021 | 0.034922123 | FALSE | sativa | 2025 |
| ENV_2025_03_0129 | 0.034799393 | FALSE | sativa | 2025 |
| ENV_2025_04_0261 | 0.03473245 | FALSE | varia | 2025 |

| code | missing_rate | excluded | taxon | batch |
| --- | --- | --- | --- | --- |
| ENV_2025_04_0491 | 0.034632035 | FALSE | NA | 2025 |
| ENV_2025_03_0043 | 0.03453162 | FALSE | sativa | 2025 |
| ENV_2025_04_0364 | 0.034341947 | FALSE | NA | 2025 |
| ENV_2025_04_0433 | 0.034286161 | FALSE | falcata | 2025 |
| EUC_MS_327 | 0.034252689 | FALSE | sativa | 2022 |
| ENV_2025_04_0549 | 0.034163431 | FALSE | sativa | 2025 |
| ENV_2025_04_0201 | 0.033817557 | FALSE | caerulea | 2025 |
| ENV_2025_04_0679 | 0.033449369 | FALSE | sativa | 2025 |
| ENV_2025_04_0749 | 0.033371268 | FALSE | sativa | 2025 |
| ENV_2025_04_0765 | 0.033025394 | FALSE | sativa | 2025 |
| ENV_2025_04_0350 | 0.032489847 | FALSE | caerulea | 2025 |
| ENV_2025_04_0355 | 0.032400589 | FALSE | falcata | 2025 |
| ENV_2025_04_0388 | 0.032177445 | FALSE | falcata | 2025 |
| ENV_2025_04_0451 | 0.03175347 | FALSE | sativa | 2025 |
| ENV_2025_04_0394 | 0.031608426 | FALSE | caerulea | 2025 |
| ENV_2025_04_0207 | 0.031452225 | FALSE | varia | 2025 |
| ENV_2025_04_0175 | 0.031307181 | FALSE | varia | 2025 |
| ENV_2025_03_0059 | 0.031262552 | FALSE | sativa | 2025 |
| ENV_2025_06_0034 | 0.031084036 | FALSE | sativa | 2025 |
| ENV_2025_04_0719 | 0.031017093 | FALSE | falcata | 2025 |
| ENV_2025_04_0380 | 0.030860892 | FALSE | falcata | 2025 |
| ENV_2025_04_0768 | 0.030537332 | FALSE | sativa | 2025 |
| EUC_MS_208 | 0.030291873 | FALSE | sativa | 2022 |
| ENV_2025_04_0251 | 0.030202615 | FALSE | falcata | 2025 |
| EUC_MS_328 | 0.030157986 | FALSE | sativa | 2022 |
| ENV_2025_04_0680 | 0.0301022 | FALSE | varia | 2025 |
| ENV_2025_04_0341 | 0.030079886 | FALSE | falcata | 2025 |
| EUC_MS_324 | 0.030068729 | FALSE | sativa | 2022 |
| ENV_2025_04_0763 | 0.029164993 | FALSE | sativa | 2025 |
| ENV_2025_04_0801 | 0.028819119 | FALSE | sativa | 2025 |
| ENV_2025_04_0804 | 0.028741018 | FALSE | varia | 2025 |
| ENV_2025_04_0538 | 0.028640603 | FALSE | caerulea | 2025 |
| ENV_2025_04_0789 | 0.028618289 | FALSE | caerulea | 2025 |
| ENV_2025_04_0136 | 0.02857366 | FALSE | sativa | 2025 |
| ENV_2025_04_0390 | 0.028294729 | FALSE | falcata | 2025 |
| ENV_2025_03_0041 | 0.0282501 | FALSE | sativa | 2025 |
| ENV_2025_06_0009 | 0.027960012 | FALSE | sativa | 2025 |
| EUC_MS_135 | 0.027759182 | FALSE | sativa | 2022 |
| EUC_MS_205 | 0.027547195 | FALSE | sativa | 2022 |
| ENV_2025_04_0332 | 0.027502566 | FALSE | caerulea | 2025 |
| ENV_2025_04_0548 | 0.027402151 | FALSE | varia | 2025 |
| ENV_2025_04_0338 | 0.027357522 | FALSE | sativa | 2025 |
| ENV_2025_04_0095 | 0.027234793 | FALSE | varia | 2025 |
| EUC_MS_322 | 0.027201321 | FALSE | sativa | 2022 |
| ENV_2025_04_0165 | 0.027156692 | FALSE | falcata | 2025 |
| ENV_2025_04_0526 | 0.027078592 | FALSE | sativa | 2025 |
| ENV_2025_04_0162 | 0.027000491 | FALSE | falcata | 2025 |
| ENV_2025_04_0268 | 0.026911233 | FALSE | NA | 2025 |
| ENV_2025_04_0517 | 0.02672156 | FALSE | caerulea | 2025 |
| EUC_MS_317 | 0.02672156 | FALSE | sativa | 2022 |

| code | missing_rate | excluded | taxon | batch |
| --- | --- | --- | --- | --- |
| ENV_2025_04_0411 | 0.026509573 | FALSE | varia | 2025 |
| ENV_2025_04_0065 | 0.026386843 | FALSE | varia | 2025 |
| ENV_2025_06_0003 | 0.026107913 | FALSE | sativa | 2025 |
| ENV_2025_04_0206 | 0.026085598 | FALSE | falcata | 2025 |
| EUC_MS_063 | 0.025951712 | FALSE | sativa | 2022 |
| ENV_2025_04_0787 | 0.025806668 | FALSE | caerulea | 2025 |
| ENV_2025_04_0293 | 0.025672781 | FALSE | sativa | 2025 |
| EUC_MS_1011 | 0.025639309 | FALSE | sativa | 2022 |
| ENV_2025_04_0377 | 0.025561209 | FALSE | caerulea | 2025 |
| ENV_2025_06_0010 | 0.025416165 | FALSE | sativa | 2025 |
| ENV_2025_04_0788 | 0.025405007 | FALSE | varia | 2025 |
| ENV_2025_04_0537 | 0.025349221 | FALSE | sativa | 2025 |
| ENV_2025_04_0383 | 0.02531575 | FALSE | varia | 2025 |
| ENV_2025_04_0513 | 0.025271121 | FALSE | sativa | 2025 |
| ENV_2025_03_0058 | 0.025215334 | FALSE | sativa | 2025 |
| ENV_2025_03_0279 | 0.024769045 | FALSE | sativa | 2025 |
| EUC_MS_017 | 0.024702102 | FALSE | sativa | 2022 |
| ENV_2025_04_0413 | 0.024635159 | FALSE | caerulea | 2025 |
| ENV_2025_04_0761 | 0.024635159 | FALSE | sativa | 2025 |
| ENV_2025_03_0330 | 0.024155398 | FALSE | sativa | 2025 |
| ENV_2025_04_0068 | 0.023954568 | FALSE | caerulea | 2025 |
| ENV_2025_04_0838 | 0.023842995 | FALSE | sativa | 2025 |
| ENV_2025_04_0746 | 0.023686794 | FALSE | varia | 2025 |
| ENV_2025_04_0779 | 0.023485964 | FALSE | varia | 2025 |
| ENV_2025_04_0378 | 0.023251662 | FALSE | caerulea | 2025 |
| ENV_2025_04_0769 | 0.023117776 | FALSE | sativa | 2025 |
| ENV_2025_04_0773 | 0.023106618 | FALSE | falcata | 2025 |
| ENV_2025_04_0132 | 0.02306199 | FALSE | varia | 2025 |
| ENV_2025_04_0758 | 0.023039675 | FALSE | sativa | 2025 |
| EUC_MS_097 | 0.023006203 | FALSE | sativa | 2022 |
| EUC_MS_033 | 0.022861159 | FALSE | sativa | 2022 |
| EUC_MS_307 | 0.022816531 | FALSE | sativa | 2022 |
| ENV_2025_04_0527 | 0.022760744 | FALSE | caerulea | 2025 |
| ENV_2025_04_0302 | 0.022704958 | FALSE | falcata | 2025 |
| ENV_2025_03_0061 | 0.022582229 | FALSE | sativa | 2025 |
| ENV_2025_04_0651 | 0.022571072 | FALSE | caerulea | 2025 |
| ENV_2025_04_0531 | 0.0225376 | FALSE | caerulea | 2025 |
| ENV_2025_04_0544 | 0.022515285 | FALSE | sativa | 2025 |
| ENV_2025_04_0238 | 0.022437185 | FALSE | sativa | 2025 |
| ENV_2025_04_0339 | 0.022426028 | FALSE | varia | 2025 |
| ENV_2025_04_0727 | 0.022403713 | FALSE | sativa | 2025 |
| P10_EUC_MS_1055 | 0.022080154 | FALSE | sativa | 2022 |
| ENV_2025_04_0493 | 0.022057839 | FALSE | NA | 2025 |
| ENV_2025_04_0780 | 0.02201321 | FALSE | caerulea | 2025 |
| ENV_2025_04_0776 | 0.021444192 | FALSE | falcata | 2025 |
| ENV_2025_04_0362 | 0.021265676 | FALSE | falcata | 2025 |
| ENV_2025_04_0087 | 0.021165261 | FALSE | caerulea | 2025 |
| ENV_2025_04_0783 | 0.021053689 | FALSE | caerulea | 2025 |
| ENV_2025_04_0786 | 0.020852858 | FALSE | caerulea | 2025 |
| ENV_2025_04_0837 | 0.020852858 | FALSE | caerulea | 2025 |

| code | missing_rate | excluded | taxon | batch |
| --- | --- | --- | --- | --- |
| ENV_2025_04_0409 | 0.020696657 | FALSE | sativa | 2025 |
| ENV_2025_04_0454 | 0.020652028 | FALSE | sativa | 2025 |
| ENV_2025_03_0468 | 0.020629714 | FALSE | sativa | 2025 |
| ENV_2025_04_0828 | 0.020495827 | FALSE | varia | 2025 |
| ENV_2025_04_0169 | 0.020384255 | FALSE | caerulea | 2025 |
| EUC_MS_342 | 0.02028384 | FALSE | sativa | 2022 |
| ENV_2025_04_0532 | 0.020250368 | FALSE | varia | 2025 |
| EUC_MS_055 | 0.020060695 | FALSE | sativa | 2022 |
| EUC_MS_202 | 0.020060695 | FALSE | sativa | 2022 |
| ENV_2025_04_0756 | 0.019826394 | FALSE | sativa | 2025 |
| ENV_2025_04_0091 | 0.019781765 | FALSE | caerulea | 2025 |
| ENV_2025_04_0254 | 0.019614406 | FALSE | caerulea | 2025 |
| ENV_2025_04_0791 | 0.019435891 | FALSE | caerulea | 2025 |
| ENV_2025_04_0601 | 0.019402419 | FALSE | varia | 2025 |
| ENV_2025_04_0017 | 0.019190432 | FALSE | sativa | 2025 |
| ENV_2025_04_0167 | 0.019112331 | FALSE | caerulea | 2025 |
| ENV_2025_03_0331 | 0.019067702 | FALSE | sativa | 2025 |
| ENV_2025_03_0044 | 0.01903423 | FALSE | sativa | 2025 |
| ENV_2025_04_0138 | 0.018978444 | FALSE | sativa | 2025 |
| ENV_2025_04_0579 | 0.018978444 | FALSE | sativa | 2025 |
| ENV_2025_06_0020 | 0.018944973 | FALSE | sativa | 2025 |
| EUC_MS_326 | 0.018777614 | FALSE | sativa | 2022 |
| ENV_2025_04_0072 | 0.018744142 | FALSE | caerulea | 2025 |
| ENV_2025_04_0520 | 0.018677199 | FALSE | falcata | 2025 |
| EUC_MS_018 | 0.018398268 | FALSE | sativa | 2022 |
| ENV_2025_04_0770 | 0.018375954 | FALSE | varia | 2025 |
| EUC_MS_1010 | 0.018297853 | FALSE | sativa | 2022 |
| ENV_2025_04_0554 | 0.01810818 | FALSE | sativa | 2025 |
| ENV_2025_04_0767 | 0.018097023 | FALSE | sativa | 2025 |
| ENV_2025_04_0839 | 0.018097023 | FALSE | sativa | 2025 |
| EUC_MS_102 | 0.017951979 | FALSE | sativa | 2022 |
| P04_EUC_MS_1017 | 0.017918508 | FALSE | sativa | 2022 |
| EUC_MS_1017 | 0.017918508 | FALSE | sativa | 2022 |
| EUC_MS_325 | 0.017818093 | FALSE | sativa | 2022 |
| ENV_2025_06_0060 | 0.017762306 | FALSE | caerulea | 2025 |
| ENV_2025_03_0266 | 0.017115187 | FALSE | NA | 2025 |
| ENV_2025_04_0259 | 0.017070558 | FALSE | falcata | 2025 |
| ENV_2025_03_0064 | 0.017059401 | FALSE | varia | 2025 |
| EUC_MS_035 | 0.017003615 | FALSE | sativa | 2022 |
| ENV_2025_04_0262 | 0.0169032 | FALSE | caerulea | 2025 |
| ENV_2025_04_0849 | 0.016869728 | FALSE | sativa | 2025 |
| ENV_2025_04_0134 | 0.016836257 | FALSE | sativa | 2025 |
| ENV_2025_04_0726 | 0.01678047 | FALSE | sativa | 2025 |
| ENV_2025_04_0774 | 0.016680055 | FALSE | falcata | 2025 |
| ENV_2025_04_0644 | 0.016624269 | FALSE | varia | 2025 |
| ENV_2025_04_0762 | 0.016624269 | FALSE | sativa | 2025 |
| EUC_MS_306 | 0.01657964 | FALSE | sativa | 2022 |
| ENV_2025_06_0059 | 0.016523854 | FALSE | caerulea | 2025 |
| ENV_2025_04_0547 | 0.016512697 | FALSE | sativa | 2025 |
| EUC_MS_103 | 0.016389967 | FALSE | sativa | 2022 |

| code | missing_rate | excluded | taxon | batch |
|---|---|---|---|---|
| ENV_2025_04_0775 | 0.016267238 | FALSE | falcata | 2025 |
| ENV_2025_04_0471 | 0.016256081 | FALSE | sativa | 2025 |
| ENV_2025_04_0545 | 0.016200295 | FALSE | sativa | 2025 |
| ENV_2025_03_0066 | 0.016044093 | FALSE | sativa | 2025 |
| EUC_MS_101 | 0.016032936 | FALSE | sativa | 2022 |
| ENV_2025_06_0017 | 0.015899049 | FALSE | sativa | 2025 |
| ENV_2025_06_0011 | 0.015787477 | FALSE | sativa | 2025 |
| EUC_MS_370 | 0.015765163 | FALSE | sativa | 2022 |
| ENV_2025_04_0533 | 0.015720534 | FALSE | sativa | 2025 |
| ENV_2025_04_0673 | 0.015709377 | FALSE | sativa | 2025 |
| ENV_2025_03_0025 | 0.015530861 | FALSE | sativa | 2025 |
| ENV_2025_06_0012 | 0.015530861 | FALSE | sativa | 2025 |
| ENV_2025_04_0488 | 0.015463918 | FALSE | varia | 2025 |
| ENV_2025_04_0703 | 0.01545276 | FALSE | caerulea | 2025 |
| ENV_2025_04_0176 | 0.015408131 | FALSE | falcata | 2025 |
| ENV_2025_04_0215 | 0.015318874 | FALSE | varia | 2025 |
| ENV_2025_03_0265 | 0.015229616 | FALSE | NA | 2025 |
| ENV_2025_04_0771 | 0.015184987 | FALSE | caerulea | 2025 |
| EUC_MS_311 | 0.015006471 | FALSE | sativa | 2022 |
| ENV_2025_04_0764 | 0.014939528 | FALSE | varia | 2025 |
| ENV_2025_04_0124 | 0.014839113 | FALSE | varia | 2025 |
| ENV_2025_04_0534 | 0.014805641 | FALSE | sativa | 2025 |
| ENV_2025_04_0600 | 0.014772169 | FALSE | caerulea | 2025 |
| ENV_2025_04_0330 | 0.014705226 | FALSE | falcata | 2025 |
| EUC_MS_109 | 0.014682912 | FALSE | sativa | 2022 |
| ENV_2025_04_0523 | 0.014638283 | FALSE | caerulea | 2025 |
| EUC_MS_264 | 0.014571339 | FALSE | sativa | 2022 |
| EUC_MS_270 | 0.014314723 | FALSE | sativa | 2022 |
| EUC_MS_0013 | 0.014314723 | FALSE | sativa | 2022 |
| ENV_2025_04_0599 | 0.014292409 | FALSE | falcata | 2025 |
| ENV_2025_04_0299 | 0.014180836 | FALSE | sativa | 2025 |
| ENV_2025_06_0016 | 0.01404695 | FALSE | sativa | 2025 |
| ENV_2025_04_0224 | 0.013834962 | FALSE | varia | 2025 |
| ENV_2025_04_0829 | 0.013768019 | FALSE | varia | 2025 |
| EUC_MS_1009 | 0.013756862 | FALSE | sativa | 2022 |
| ENV_2025_04_0565 | 0.013701076 | FALSE | varia | 2025 |
| ENV_2025_04_0142 | 0.013678761 | FALSE | sativa | 2025 |
| EUC_MS_2587 | 0.013622975 | FALSE | sativa | 2022 |
| ENV_2025_04_0291 | 0.01352256 | FALSE | varia | 2025 |
| ENV_2025_04_0412 | 0.013466774 | FALSE | varia | 2025 |
| ENV_2025_04_0657 | 0.013466774 | FALSE | falcata | 2025 |
| ENV_2025_03_0082 | 0.01339983 | FALSE | sativa | 2025 |
| ENV_2025_04_0463 | 0.013355201 | FALSE | sativa | 2025 |
| EUC_MS_269 | 0.013254786 | FALSE | sativa | 2022 |
| ENV_2025_04_0552 | 0.013199 | FALSE | sativa | 2025 |
| ENV_2025_06_0005 | 0.013176686 | FALSE | sativa | 2025 |
| ENV_2025_04_0558 | 0.013143214 | FALSE | falcata | 2025 |
| ENV_2025_04_0295 | 0.013132057 | FALSE | caerulea | 2025 |
| ENV_2025_04_0711 | 0.013087428 | FALSE | sativa | 2025 |
| EUC_MS_059 | 0.013065114 | FALSE | sativa | 2022 |

| code | missing_rate | excluded | taxon | batch |
| --- | --- | --- | --- | --- |
| EUC_MS_214 | 0.013065114 | FALSE | sativa | 2022 |
| ENV_2025_04_0802 | 0.013053956 | FALSE | sativa | 2025 |
| EUC_MS_2586 | 0.01292007 | FALSE | sativa | 2022 |
| ENV_2025_04_0536 | 0.012908912 | FALSE | varia | 2025 |
| ENV_2025_03_0153 | 0.012897755 | FALSE | sativa | 2025 |
| ENV_2025_03_0085 | 0.012875441 | FALSE | caerulea | 2025 |
| ENV_2025_03_0079 | 0.012841969 | FALSE | sativa | 2025 |
| EUC_MS_131 | 0.012741554 | FALSE | sativa | 2022 |
| ENV_2025_04_0260 | 0.012618824 | FALSE | caerulea | 2025 |
| ENV_2025_04_0699 | 0.012484938 | FALSE | caerulea | 2025 |
| ENV_2025_04_0781 | 0.012473781 | FALSE | varia | 2025 |
| P01_EUC_MS_1022 | 0.012373365 | FALSE | sativa | 2022 |
| EUC_MS_1013 | 0.012351051 | FALSE | sativa | 2022 |
| ENV_2025_03_0289 | 0.012306422 | FALSE | sativa | 2025 |
| ENV_2025_04_0104 | 0.01227295 | FALSE | sativa | 2025 |
| ENV_2025_04_0616 | 0.012206007 | FALSE | sativa | 2025 |
| ENV_2025_04_0490 | 0.012127906 | FALSE | NA | 2025 |
| ENV_2025_04_0247 | 0.012116749 | FALSE | sativa | 2025 |
| ENV_2025_04_0081 | 0.011982862 | FALSE | caerulea | 2025 |
| ENV_2025_04_0092 | 0.011949391 | FALSE | falcata | 2025 |
| EUC_MS_001 | 0.011848976 | FALSE | sativa | 2022 |
| EUC_MS_004 | 0.011837819 | FALSE | sativa | 2022 |
| ENV_2025_04_0542 | 0.011804347 | FALSE | sativa | 2025 |
| EUC_MS_019 | 0.01179319 | FALSE | sativa | 2022 |
| ENV_2025_04_0846 | 0.011681617 | FALSE | sativa | 2025 |
| ENV_2025_04_0760 | 0.011558888 | FALSE | sativa | 2025 |
| ENV_2025_04_0415 | 0.01146963 | FALSE | varia | 2025 |
| ENV_2025_04_0706 | 0.011458473 | FALSE | falcata | 2025 |
| EUC_MS_258 | 0.011458473 | FALSE | sativa | 2022 |
| ENV_2025_04_0173 | 0.011447316 | FALSE | caerulea | 2025 |
| EUC_MS_117 | 0.011380372 | FALSE | sativa | 2022 |
| EUC_MS_2597 | 0.011335743 | FALSE | sativa | 2022 |
| EUC_MS_2585 | 0.011157228 | FALSE | sativa | 2022 |
| EUC_MS_2191 | 0.011101442 | FALSE | sativa | 2022 |
| ENV_2025_04_0382 | 0.011079127 | FALSE | caerulea | 2025 |
| ENV_2025_04_0170 | 0.011034498 | FALSE | sativa | 2025 |
| ENV_2025_04_0135 | 0.011012184 | FALSE | caerulea | 2025 |
| ENV_2025_04_0778 | 0.010878297 | FALSE | varia | 2025 |
| ENV_2025_04_0785 | 0.010855983 | FALSE | caerulea | 2025 |
| EUC_MS_364 | 0.010800196 | FALSE | sativa | 2022 |
| ENV_2025_04_0367 | 0.010755567 | FALSE | varia | 2025 |
| ENV_2025_04_0777 | 0.010699781 | FALSE | caerulea | 2025 |
| ENV_2025_03_0281 | 0.010621681 | FALSE | sativa | 2025 |
| EUC_MS_1016 | 0.010565895 | FALSE | sativa | 2022 |
| ENV_2025_04_0163 | 0.010554737 | FALSE | varia | 2025 |
| ENV_2025_04_0211 | 0.010532423 | FALSE | sativa | 2025 |
| EUC_MS_003 | 0.010532423 | FALSE | sativa | 2022 |
| EUC_MS_099 | 0.010510108 | FALSE | sativa | 2022 |
| ENV_2025_04_0414 | 0.010454322 | FALSE | caerulea | 2025 |
| ENV_2025_04_0535 | 0.010443165 | FALSE | varia | 2025 |

| code | missing_rate | excluded | taxon | batch |
| --- | --- | --- | --- | --- |
| ENV_2025_04_0728 | 0.010443165 | FALSE | sativa | 2025 |
| ENV_2025_04_0066 | 0.010309278 | FALSE | caerulea | 2025 |
| ENV_2025_04_0553 | 0.010309278 | FALSE | sativa | 2025 |
| ENV_2025_04_0292 | 0.010286964 | FALSE | sativa | 2025 |
| ENV_2025_04_0152 | 0.010264649 | FALSE | varia | 2025 |
| EUC_MS_100 | 0.010220021 | FALSE | sativa | 2022 |
| EUC_MS_0312 | 0.010197706 | FALSE | sativa | 2022 |
| EUC_MS_267 | 0.010186549 | FALSE | sativa | 2022 |
| EUC_MS_321 | 0.010119605 | FALSE | sativa | 2022 |
| ENV_2025_04_0222 | 0.010097291 | FALSE | falcata | 2025 |
| ENV_2025_04_0563 | 0.009840675 | FALSE | caerulea | 2025 |
| ENV_2025_03_0176 | 0.00981836 | FALSE | varia | 2025 |
| ENV_2025_03_0060 | 0.009695631 | FALSE | sativa | 2025 |
| ENV_2025_04_0725 | 0.009595216 | FALSE | sativa | 2025 |
| ENV_2025_04_0456 | 0.009561744 | FALSE | falcata | 2025 |
| EUC_MS_1014 | 0.009483644 | FALSE | sativa | 2022 |
| ENV_2025_04_0128 | 0.009394386 | FALSE | falcata | 2025 |
| ENV_2025_04_0792 | 0.009327442 | FALSE | falcata | 2025 |
| ENV_2025_04_0019 | 0.009271656 | FALSE | falcata | 2025 |
| ENV_2025_04_0141 | 0.009070826 | FALSE | falcata | 2025 |
| EUC_MS_268 | 0.009037354 | FALSE | sativa | 2022 |
| ENV_2025_03_0290 | 0.008948097 | FALSE | sativa | 2025 |
| ENV_2025_04_0755 | 0.008858839 | FALSE | sativa | 2025 |
| EUC_MS_320 | 0.008847682 | FALSE | sativa | 2022 |
| ENV_2025_04_0702 | 0.00881421 | FALSE | falcata | 2025 |
| ENV_2025_04_0593 | 0.008803053 | FALSE | caerulea | 2025 |
| EUC_MS_265 | 0.008758424 | FALSE | sativa | 2022 |
| ENV_2025_04_0597 | 0.008736109 | FALSE | varia | 2025 |
| ENV_2025_03_0437 | 0.008680323 | FALSE | sativa | 2025 |
| EUC_MS_138 | 0.008680323 | FALSE | sativa | 2022 |
| ENV_2025_03_0047 | 0.008624537 | FALSE | sativa | 2025 |
| ENV_2025_04_0242 | 0.008602223 | FALSE | sativa | 2025 |
| ENV_2025_06_0044 | 0.008591065 | FALSE | sativa | 2025 |
| EUC_MS_255 | 0.008546436 | FALSE | sativa | 2022 |
| ENV_2025_04_0864 | 0.008512965 | FALSE | varia | 2025 |
| ENV_2025_04_0352 | 0.008501807 | FALSE | varia | 2025 |
| ENV_2025_04_0453 | 0.00849065 | FALSE | sativa | 2025 |
| ENV_2025_03_0063 | 0.008446021 | FALSE | falcata | 2025 |
| ENV_2025_04_0387 | 0.008267506 | FALSE | caerulea | 2025 |
| ENV_2025_03_0481 | 0.008256348 | FALSE | falcata | 2025 |
| ENV_2025_06_0028 | 0.00821172 | FALSE | sativa | 2025 |
| ENV_2025_04_0130 | 0.008200562 | FALSE | varia | 2025 |
| EUC_MS_174 | 0.008077833 | FALSE | sativa | 2022 |
| ENV_2025_03_0254 | 0.008066676 | FALSE | sativa | 2025 |
| ENV_2025_06_0040 | 0.008066676 | FALSE | sativa | 2025 |
| EUC_MS_316 | 0.008066676 | FALSE | sativa | 2022 |
| ENV_2025_04_0257 | 0.008055518 | FALSE | varia | 2025 |
| ENV_2025_04_0397 | 0.008055518 | FALSE | sativa | 2025 |
| ENV_2025_06_0004 | 0.008033204 | FALSE | sativa | 2025 |
| ENV_2025_03_0057 | 0.008022047 | FALSE | sativa | 2025 |

| code | missing_rate | excluded | taxon | batch |
| --- | --- | --- | --- | --- |
| ENV_2025_06_0035 | 0.007910474 | FALSE | sativa | 2025 |
| ENV_2025_03_0283 | 0.007821217 | FALSE | sativa | 2025 |
| ENV_2025_03_0002 | 0.007787745 | FALSE | sativa | 2025 |
| ENV_2025_03_0145 | 0.007743116 | FALSE | sativa | 2025 |
| ENV_2025_04_0018 | 0.007720802 | FALSE | sativa | 2025 |
| ENV_2025_04_0171 | 0.007653858 | FALSE | caerulea | 2025 |
| ENV_2025_03_0009 | 0.007620386 | FALSE | sativa | 2025 |
| ENV_2025_04_0102 | 0.007609229 | FALSE | falcata | 2025 |
| ENV_2025_04_0097 | 0.007531129 | FALSE | sativa | 2025 |
| ENV_2025_03_0065 | 0.007508814 | FALSE | sativa | 2025 |
| ENV_2025_04_0209 | 0.0074865 | FALSE | sativa | 2025 |
| EUC_MS_163 | 0.007475343 | FALSE | sativa | 2022 |
| ENV_2025_04_0459 | 0.007441871 | FALSE | varia | 2025 |
| EUC_MS_149 | 0.007430714 | FALSE | sativa | 2022 |
| ENV_2025_03_0291 | 0.007419556 | FALSE | sativa | 2025 |
| ENV_2025_04_0416 | 0.007419556 | FALSE | varia | 2025 |
| ENV_2025_04_0071 | 0.007386085 | FALSE | caerulea | 2025 |
| ENV_2025_04_0859 | 0.007386085 | FALSE | varia | 2025 |
| P01_EUC_MS_1021 | 0.007386085 | FALSE | sativa | 2022 |
| ENV_2025_04_0582 | 0.007319141 | FALSE | falcata | 2025 |
| ENV_2025_04_0067 | 0.00728567 | FALSE | sativa | 2025 |
| ENV_2025_04_0473 | 0.007218726 | FALSE | sativa | 2025 |
| ENV_2025_03_0084 | 0.007207569 | FALSE | sativa | 2025 |
| EUC_MS_210 | 0.007196412 | FALSE | sativa | 2022 |
| EUC_MS_256 | 0.007185255 | FALSE | sativa | 2022 |
| ENV_2025_04_0529 | 0.007174097 | FALSE | varia | 2025 |
| EUC_MS_221 | 0.007151783 | FALSE | sativa | 2022 |
| EUC_MS_259 | 0.007151783 | FALSE | sativa | 2022 |
| ENV_2025_04_0043 | 0.00708484 | FALSE | sativa | 2025 |
| ENV_2025_03_0471 | 0.007051368 | FALSE | sativa | 2025 |
| ENV_2025_04_0126 | 0.007051368 | FALSE | falcata | 2025 |
| ENV_2025_04_0697 | 0.007051368 | FALSE | caerulea | 2025 |
| ENV_2025_04_0528 | 0.007029053 | FALSE | varia | 2025 |
| ENV_2025_04_0376 | 0.00696211 | FALSE | sativa | 2025 |
| ENV_2025_06_0058 | 0.006906324 | FALSE | sativa | 2025 |
| ENV_2025_04_0863 | 0.006884009 | FALSE | varia | 2025 |
| ENV_2025_03_0075 | 0.006839381 | FALSE | falcata | 2025 |
| EUC_MS_272 | 0.006828223 | FALSE | sativa | 2022 |
| ENV_2025_03_0190 | 0.006817066 | FALSE | NA | 2025 |
| ENV_2025_04_0305 | 0.006817066 | FALSE | varia | 2025 |
| ENV_2025_04_0398 | 0.006783594 | FALSE | sativa | 2025 |
| ENV_2025_04_0342 | 0.006772437 | FALSE | sativa | 2025 |
| EUC_MS_002 | 0.006772437 | FALSE | sativa | 2022 |
| ENV_2025_04_0402 | 0.006705494 | FALSE | sativa | 2025 |
| EUC_MS_305 | 0.006694337 | FALSE | sativa | 2022 |
| ENV_2025_03_0293 | 0.006660865 | FALSE | sativa | 2025 |
| ENV_2025_03_0062 | 0.006627393 | FALSE | sativa | 2025 |
| ENV_2025_06_0019 | 0.006627393 | FALSE | sativa | 2025 |
| ENV_2025_04_0540 | 0.006616236 | FALSE | sativa | 2025 |
| ENV_2025_03_0273 | 0.006571607 | FALSE | sativa | 2025 |

| code | missing_rate | excluded | taxon | batch |
|---|---|---|---|---|
| ENV_2025_03_0174 | 0.006538135 | FALSE | sativa | 2025 |
| ENV_2025_04_0850 | 0.006504664 | FALSE | sativa | 2025 |
| ENV_2025_04_0615 | 0.006493506 | FALSE | sativa | 2025 |
| EUC_MS_108 | 0.006471192 | FALSE | sativa | 2022 |
| ENV_2025_04_0361 | 0.006404249 | FALSE | sativa | 2025 |
| EUC_MS_2240 | 0.006404249 | FALSE | sativa | 2022 |
| ENV_2025_04_0249 | 0.006393091 | FALSE | sativa | 2025 |
| ENV_2025_04_0096 | 0.006348463 | FALSE | varia | 2025 |
| ENV_2025_04_0800 | 0.006337305 | FALSE | varia | 2025 |
| EUC_MS_2193 | 0.006337305 | FALSE | sativa | 2022 |
| ENV_2025_04_0519 | 0.006326148 | FALSE | sativa | 2025 |
| ENV_2025_04_0230 | 0.006281519 | FALSE | falcata | 2025 |
| EUC_MS_2197 | 0.006281519 | FALSE | sativa | 2022 |
| ENV_2025_03_0070 | 0.006259205 | FALSE | sativa | 2025 |
| ENV_2025_06_0006 | 0.006259205 | FALSE | sativa | 2025 |
| ENV_2025_04_0161 | 0.006248047 | FALSE | varia | 2025 |
| ENV_2025_04_0772 | 0.006203419 | FALSE | sativa | 2025 |
| EUC_MS_2589 | 0.006192261 | FALSE | sativa | 2022 |
| ENV_2025_04_0480 | 0.006136475 | FALSE | sativa | 2025 |
| EUC_MS_206 | 0.006125318 | FALSE | sativa | 2022 |
| ENV_2025_04_0133 | 0.006103004 | FALSE | varia | 2025 |
| ENV_2025_04_0204 | 0.006091846 | FALSE | falcata | 2025 |
| EUC_MS_313 | 0.006069532 | FALSE | sativa | 2022 |
| ENV_2025_04_0467 | 0.006047217 | FALSE | sativa | 2025 |
| ENV_2025_03_0045 | 0.006002588 | FALSE | sativa | 2025 |
| EUC_MS_219 | 0.006002588 | FALSE | sativa | 2022 |
| ENV_2025_04_0031 | 0.005969117 | FALSE | caerulea | 2025 |
| ENV_2025_04_0304 | 0.00595796 | FALSE | falcata | 2025 |
| ENV_2025_04_0368 | 0.005924488 | FALSE | varia | 2025 |
| ENV_2025_04_0465 | 0.005879859 | FALSE | sativa | 2025 |
| ENV_2025_04_0298 | 0.005857545 | FALSE | falcata | 2025 |
| EUC_MS_254 | 0.005857545 | FALSE | sativa | 2022 |
| ENV_2025_04_0808 | 0.00583523 | FALSE | sativa | 2025 |
| ENV_2025_04_0030 | 0.005824073 | FALSE | sativa | 2025 |
| EUC_MS_139 | 0.005812916 | FALSE | sativa | 2022 |
| ENV_2025_04_0596 | 0.005801758 | FALSE | caerulea | 2025 |
| ENV_2025_03_0292 | 0.005790601 | FALSE | sativa | 2025 |
| ENV_2025_06_0031 | 0.005790601 | FALSE | sativa | 2025 |
| ENV_2025_04_0349 | 0.005768287 | FALSE | varia | 2025 |
| EUC_MS_314 | 0.005712501 | FALSE | sativa | 2022 |
| EUC_MS_1015 | 0.005667872 | FALSE | sativa | 2022 |
| ENV_2025_03_0252 | 0.005645557 | FALSE | sativa | 2025 |
| ENV_2025_04_0340 | 0.005578614 | FALSE | sativa | 2025 |
| EUC_MS_130 | 0.005567457 | FALSE | sativa | 2022 |
| ENV_2025_06_0033 | 0.005556299 | FALSE | sativa | 2025 |
| ENV_2025_03_0069 | 0.005522828 | FALSE | sativa | 2025 |
| ENV_2025_06_0067 | 0.005500513 | FALSE | sativa | 2025 |
| EUC_MS_168 | 0.005500513 | FALSE | sativa | 2022 |
| ENV_2025_03_0447 | 0.005455884 | FALSE | sativa | 2025 |
| ENV_2025_04_0137 | 0.005400098 | FALSE | sativa | 2025 |

| code | missing_rate | excluded | taxon | batch |
| --- | --- | --- | --- | --- |
| ENV_2025_04_0557 | 0.005400098 | FALSE | sativa | 2025 |
| EUC_MS_215 | 0.005400098 | FALSE | sativa | 2022 |
| ENV_2025_06_0026 | 0.005377784 | FALSE | sativa | 2025 |
| ENV_2025_04_0642 | 0.005377784 | FALSE | caerulea | 2025 |
| P01_EUC_MS_1024 | 0.005355469 | FALSE | sativa | 2022 |
| ENV_2025_04_0796 | 0.005344312 | FALSE | sativa | 2025 |
| ENV_2025_03_0253 | 0.005266211 | FALSE | sativa | 2025 |
| ENV_2025_04_0717 | 0.005266211 | FALSE | sativa | 2025 |
| ENV_2025_04_0244 | 0.005243897 | FALSE | sativa | 2025 |
| ENV_2025_06_0037 | 0.005165796 | FALSE | sativa | 2025 |
| ENV_2025_06_0038 | 0.005154639 | FALSE | sativa | 2025 |
| ENV_2025_04_0564 | 0.005143482 | FALSE | varia | 2025 |
| ENV_2025_03_0016 | 0.005132325 | FALSE | varia | 2025 |
| EUC_MS_058 | 0.005121167 | FALSE | sativa | 2022 |
| ENV_2025_03_0125 | 0.00511001 | FALSE | sativa | 2025 |
| ENV_2025_06_0045 | 0.005098853 | FALSE | sativa | 2025 |
| ENV_2025_04_0567 | 0.005076539 | FALSE | varia | 2025 |
| EUC_MS_120 | 0.005076539 | FALSE | sativa | 2022 |
| EUC_MS_261 | 0.005076539 | FALSE | sativa | 2022 |
| EUC_MS_0257 | 0.005076539 | FALSE | sativa | 2022 |
| EUC_MS_114 | 0.005065381 | FALSE | sativa | 2022 |
| ENV_2025_04_0021 | 0.00503191 | FALSE | sativa | 2025 |
| ENV_2025_04_0374 | 0.00503191 | FALSE | sativa | 2025 |
| ENV_2025_04_0032 | 0.005020752 | FALSE | sativa | 2025 |
| ENV_2025_06_0029 | 0.004987281 | FALSE | sativa | 2025 |
| ENV_2025_04_0334 | 0.004964966 | FALSE | falcata | 2025 |
| EUC_MS_201 | 0.004953809 | FALSE | sativa | 2022 |
| EUC_MS_165 | 0.004942652 | FALSE | sativa | 2022 |
| ENV_2025_04_0088 | 0.004920337 | FALSE | sativa | 2025 |
| ENV_2025_04_0308 | 0.00490918 | FALSE | sativa | 2025 |
| EUC_MS_068 | 0.00490918 | FALSE | sativa | 2022 |
| ENV_2025_03_0076 | 0.004898023 | FALSE | falcata | 2025 |
| ENV_2025_04_0410 | 0.004875708 | FALSE | caerulea | 2025 |
| ENV_2025_04_0476 | 0.004875708 | FALSE | sativa | 2025 |
| EUC_MS_380 | 0.004875708 | FALSE | sativa | 2022 |
| ENV_2025_04_0853 | 0.004853394 | FALSE | sativa | 2025 |
| ENV_2025_03_0344 | 0.004842237 | FALSE | sativa | 2025 |
| ENV_2025_04_0164 | 0.004842237 | FALSE | sativa | 2025 |
| ENV_2025_04_0854 | 0.004842237 | FALSE | sativa | 2025 |
| EUC_MS_2229 | 0.00483108 | FALSE | sativa | 2022 |
| ENV_2025_06_0024 | 0.004752979 | FALSE | sativa | 2025 |
| EUC_MS_381 | 0.004741822 | FALSE | sativa | 2022 |
| ENV_2025_06_0066 | 0.004730665 | FALSE | sativa | 2025 |
| ENV_2025_03_0294 | 0.004697193 | FALSE | sativa | 2025 |
| ENV_2025_04_0841 | 0.004663721 | FALSE | sativa | 2025 |
| ENV_2025_03_0347 | 0.004630249 | FALSE | sativa | 2025 |
| ENV_2025_04_0363 | 0.004596778 | FALSE | sativa | 2025 |
| ENV_2025_04_0856 | 0.004596778 | FALSE | sativa | 2025 |
| ENV_2025_06_0030 | 0.004585621 | FALSE | sativa | 2025 |
| ENV_2025_03_0080 | 0.004563306 | FALSE | sativa | 2025 |

| code | missing_rate | excluded | taxon | batch |
| --- | --- | --- | --- | --- |
| ENV_2025_04_0848 | 0.004485206 | FALSE | sativa | 2025 |
| ENV_2025_04_0612 | 0.004462891 | FALSE | sativa | 2025 |
| ENV_2025_03_0343 | 0.004440577 | FALSE | sativa | 2025 |
| ENV_2025_04_0127 | 0.004440577 | FALSE | caerulea | 2025 |
| ENV_2025_04_0289 | 0.004440577 | FALSE | NA | 2025 |
| ENV_2025_04_0237 | 0.004418262 | FALSE | varia | 2025 |
| EUC_MS_113 | 0.004418262 | FALSE | sativa | 2022 |
| ENV_2025_03_0036 | 0.004407105 | FALSE | sativa | 2025 |
| ENV_2025_04_0290 | 0.004317847 | FALSE | sativa | 2025 |
| ENV_2025_04_0843 | 0.004317847 | FALSE | sativa | 2025 |
| ENV_2025_04_0614 | 0.004295533 | FALSE | sativa | 2025 |
| ENV_2025_03_0457 | 0.004262061 | FALSE | sativa | 2025 |
| ENV_2025_04_0047 | 0.004262061 | FALSE | sativa | 2025 |
| ENV_2025_06_0050 | 0.004206275 | FALSE | sativa | 2025 |
| ENV_2025_06_0041 | 0.00418396 | FALSE | sativa | 2025 |
| ENV_2025_04_0372 | 0.00418396 | FALSE | sativa | 2025 |
| EUC_MS_386 | 0.00418396 | FALSE | sativa | 2022 |
| ENV_2025_03_0040 | 0.004150489 | FALSE | sativa | 2025 |
| EUC_MS_1019 | 0.004150489 | FALSE | falcata | 2022 |
| ENV_2025_03_0287 | 0.004128174 | FALSE | sativa | 2025 |
| EUC_MS_315 | 0.00410586 | FALSE | sativa | 2022 |
| ENV_2025_03_0251 | 0.004094703 | FALSE | sativa | 2025 |
| ENV_2025_04_0408 | 0.004094703 | FALSE | sativa | 2025 |
| ENV_2025_04_0594 | 0.004094703 | FALSE | sativa | 2025 |
| ENV_2025_04_0101 | 0.004083545 | FALSE | sativa | 2025 |
| ENV_2025_04_0836 | 0.004083545 | FALSE | sativa | 2025 |
| ENV_2025_06_0063 | 0.004072388 | FALSE | sativa | 2025 |
| ENV_2025_03_0068 | 0.004061231 | FALSE | sativa | 2025 |
| ENV_2025_04_0525 | 0.004050074 | FALSE | caerulea | 2025 |
| ENV_2025_04_0568 | 0.004027759 | FALSE | varia | 2025 |
| ENV_2025_04_0205 | 0.004005445 | FALSE | sativa | 2025 |
| EUC_MS_155 | 0.003960816 | FALSE | sativa | 2022 |
| ENV_2025_04_0458 | 0.003949659 | FALSE | varia | 2025 |
| ENV_2025_06_0036 | 0.00390503 | FALSE | sativa | 2025 |
| ENV_2025_03_0288 | 0.003882715 | FALSE | sativa | 2025 |
| ENV_2025_04_0139 | 0.003882715 | FALSE | varia | 2025 |
| ENV_2025_04_0541 | 0.003804615 | FALSE | sativa | 2025 |
| ENV_2025_04_0404 | 0.003793457 | FALSE | sativa | 2025 |
| ENV_2025_03_0480 | 0.003759986 | FALSE | sativa | 2025 |
| ENV_2025_06_0054 | 0.003759986 | FALSE | sativa | 2025 |
| ENV_2025_04_0307 | 0.003759986 | FALSE | sativa | 2025 |
| EUC_MS_294 | 0.003748828 | FALSE | sativa | 2022 |
| ENV_2025_04_0621 | 0.003737671 | FALSE | sativa | 2025 |
| EUC_MS_338 | 0.003737671 | FALSE | sativa | 2022 |
| EUC_MS_167 | 0.003726514 | FALSE | sativa | 2022 |
| EUC_MS_060 | 0.003715357 | FALSE | sativa | 2022 |
| ENV_2025_04_0595 | 0.0037042 | FALSE | falcata | 2025 |
| EUC_MS_2213 | 0.003693042 | FALSE | sativa | 2022 |
| ENV_2025_03_0328 | 0.003670728 | FALSE | sativa | 2025 |
| ENV_2025_04_0366 | 0.003670728 | FALSE | sativa | 2025 |

| code | missing_rate | excluded | taxon | batch |
| --- | --- | --- | --- | --- |
| ENV_2025_04_0370 | 0.003614942 | FALSE | sativa | 2025 |
| EUC_MS_006 | 0.003614942 | FALSE | sativa | 2022 |
| EUC_MS_266 | 0.003603785 | FALSE | sativa | 2022 |
| ENV_2025_04_0089 | 0.00358147 | FALSE | falcata | 2025 |
| ENV_2025_04_0569 | 0.00358147 | FALSE | varia | 2025 |
| ENV_2025_04_0046 | 0.003570313 | FALSE | sativa | 2025 |
| ENV_2025_03_0116 | 0.003547998 | FALSE | sativa | 2025 |
| ENV_2025_04_0306 | 0.003536841 | FALSE | sativa | 2025 |
| EUC_MS_106 | 0.003525684 | FALSE | sativa | 2022 |
| ENV_2025_04_0407 | 0.003503369 | FALSE | sativa | 2025 |
| ENV_2025_06_0061 | 0.003481055 | FALSE | sativa | 2025 |
| ENV_2025_04_0555 | 0.003481055 | FALSE | sativa | 2025 |
| ENV_2025_04_0602 | 0.003481055 | FALSE | varia | 2025 |
| EUC_MS_285 | 0.003481055 | FALSE | sativa | 2022 |
| ENV_2025_04_0122 | 0.003469898 | FALSE | varia | 2025 |
| EUC_MS_107 | 0.003469898 | FALSE | sativa | 2022 |
| ENV_2025_03_0123 | 0.003436426 | FALSE | sativa | 2025 |
| ENV_2025_06_0022 | 0.003425269 | FALSE | sativa | 2025 |
| EUC_MS_2238 | 0.003425269 | FALSE | sativa | 2022 |
| ENV_2025_04_0524 | 0.003414112 | FALSE | sativa | 2025 |
| EUC_MS_037 | 0.003414112 | FALSE | sativa | 2022 |
| EUC_MS_263 | 0.003391797 | FALSE | sativa | 2022 |
| ENV_2025_03_0244 | 0.003358326 | FALSE | sativa | 2025 |
| ENV_2025_04_0146 | 0.003358326 | FALSE | sativa | 2025 |
| ENV_2025_04_0604 | 0.003358326 | FALSE | varia | 2025 |
| EUC_MS_070 | 0.003324854 | FALSE | sativa | 2022 |
| ENV_2025_04_0521 | 0.003313697 | FALSE | falcata | 2025 |
| P10_EUC_MS_1049 | 0.003302539 | FALSE | sativa | 2022 |
| ENV_2025_04_0365 | 0.003291382 | FALSE | sativa | 2025 |
| ENV_2025_04_0232 | 0.003269068 | FALSE | sativa | 2025 |
| ENV_2025_04_0468 | 0.003269068 | FALSE | sativa | 2025 |
| ENV_2025_04_0129 | 0.00325791 | FALSE | sativa | 2025 |
| ENV_2025_03_0039 | 0.003235596 | FALSE | sativa | 2025 |
| EUC_MS_251 | 0.003213282 | FALSE | sativa | 2022 |
| EUC_MS_203 | 0.003202124 | FALSE | sativa | 2022 |
| ENV_2025_03_0243 | 0.003190967 | FALSE | sativa | 2025 |
| ENV_2025_04_0223 | 0.003190967 | FALSE | varia | 2025 |
| EUC_MS_378 | 0.003190967 | FALSE | sativa | 2022 |
| ENV_2025_03_0172 | 0.00317981 | FALSE | sativa | 2025 |
| ENV_2025_06_0046 | 0.003157495 | FALSE | sativa | 2025 |
| EUC_MS_319 | 0.003146338 | FALSE | sativa | 2022 |
| P04_EUC_MS_1062 | 0.003146338 | FALSE | sativa | 2022 |
| ENV_2025_04_0460 | 0.003112867 | FALSE | sativa | 2025 |
| ENV_2025_04_0619 | 0.003112867 | FALSE | sativa | 2025 |
| ENV_2025_04_0852 | 0.003101709 | FALSE | sativa | 2025 |
| EUC_MS_244 | 0.003101709 | FALSE | sativa | 2022 |
| EUC_MS_177 | 0.003079395 | FALSE | sativa | 2022 |
| EUC_MS_150 | 0.003068238 | FALSE | sativa | 2022 |
| ENV_2025_06_0042 | 0.003034766 | FALSE | sativa | 2025 |
| ENV_2025_04_0025 | 0.003023609 | FALSE | sativa | 2025 |

| code | missing_rate | excluded | taxon | batch |
| --- | --- | --- | --- | --- |
| ENV_2025_04_0160 | 0.003001294 | FALSE | sativa | 2025 |
| EUC_MS_044 | 0.003001294 | FALSE | sativa | 2022 |
| P06_EUC_MS_1026 | 0.003001294 | FALSE | sativa | 2022 |
| ENV_2025_04_0720 | 0.00297898 | FALSE | falcata | 2025 |
| EUC_MS_323 | 0.00297898 | FALSE | sativa | 2022 |
| ENV_2025_04_0212 | 0.002967823 | FALSE | sativa | 2025 |
| ENV_2025_04_0310 | 0.002967823 | FALSE | sativa | 2025 |
| EUC_MS_007 | 0.002956665 | FALSE | sativa | 2022 |
| P09_EUC_MS_1066 | 0.002945508 | FALSE | sativa | 2022 |
| ENV_2025_04_0584 | 0.002934351 | FALSE | sativa | 2025 |
| EUC_MS_116 | 0.002923194 | FALSE | sativa | 2022 |
| EUC_MS_204 | 0.002923194 | FALSE | sativa | 2022 |
| ENV_2025_03_0458 | 0.002912036 | FALSE | sativa | 2025 |
| ENV_2025_04_0241 | 0.002889722 | FALSE | sativa | 2025 |
| EUC_MS_284 | 0.002889722 | FALSE | sativa | 2022 |
| ENV_2025_04_0530 | 0.002878565 | FALSE | varia | 2025 |
| ENV_2025_04_0216 | 0.002867408 | FALSE | sativa | 2025 |
| ENV_2025_04_0603 | 0.00285625 | FALSE | sativa | 2025 |
| ENV_2025_03_0277 | 0.002845093 | FALSE | sativa | 2025 |
| ENV_2025_03_0470 | 0.002833936 | FALSE | sativa | 2025 |
| ENV_2025_04_0023 | 0.002833936 | FALSE | sativa | 2025 |
| ENV_2025_06_0023 | 0.002822779 | FALSE | sativa | 2025 |
| ENV_2025_06_0062 | 0.002822779 | FALSE | sativa | 2025 |
| EUC_MS_363 | 0.002822779 | FALSE | sativa | 2022 |
| ENV_2025_04_0668 | 0.002789307 | FALSE | sativa | 2025 |
| ENV_2025_06_0065 | 0.00277815 | FALSE | sativa | 2025 |
| ENV_2025_04_0311 | 0.00277815 | FALSE | caerulea | 2025 |
| ENV_2025_04_0472 | 0.002766992 | FALSE | sativa | 2025 |
| ENV_2025_04_0123 | 0.002755835 | FALSE | sativa | 2025 |
| EUC_MS_053 | 0.002755835 | FALSE | sativa | 2022 |
| EUC_MS_119 | 0.002755835 | FALSE | sativa | 2022 |
| ENV_2025_03_0032 | 0.002733521 | FALSE | sativa | 2025 |
| ENV_2025_03_0521 | 0.002733521 | FALSE | sativa | 2025 |
| ENV_2025_04_0098 | 0.002733521 | FALSE | sativa | 2025 |
| ENV_2025_03_0091 | 0.002711206 | FALSE | sativa | 2025 |
| ENV_2025_03_0475 | 0.002711206 | FALSE | sativa | 2025 |
| ENV_2025_04_0559 | 0.002711206 | FALSE | sativa | 2025 |
| ENV_2025_04_0297 | 0.002700049 | FALSE | sativa | 2025 |
| ENV_2025_04_0344 | 0.002700049 | FALSE | sativa | 2025 |
| ENV_2025_06_0071 | 0.002688892 | FALSE | sativa | 2025 |
| ENV_2025_04_0217 | 0.002688892 | FALSE | caerulea | 2025 |
| EUC_MS_365 | 0.002688892 | FALSE | sativa | 2022 |
| EUC_MS_0060 | 0.002677735 | FALSE | sativa | 2022 |
| ENV_2025_04_0203 | 0.002666577 | FALSE | sativa | 2025 |
| ENV_2025_04_0851 | 0.002666577 | FALSE | sativa | 2025 |
| ENV_2025_04_0561 | 0.00265542 | FALSE | sativa | 2025 |
| ENV_2025_04_0144 | 0.002644263 | FALSE | sativa | 2025 |
| ENV_2025_04_0042 | 0.002633106 | FALSE | varia | 2025 |
| ENV_2025_04_0093 | 0.002633106 | FALSE | sativa | 2025 |
| ENV_2025_04_0405 | 0.002621948 | FALSE | varia | 2025 |

| code | missing_rate | excluded | taxon | batch |
| --- | --- | --- | --- | --- |
| EUC_MS_011 | 0.002621948 | FALSE | sativa | 2022 |
| EUC_MS_2239 | 0.002621948 | FALSE | sativa | 2022 |
| ENV_2025_03_0004 | 0.002599634 | FALSE | sativa | 2025 |
| ENV_2025_04_0669 | 0.002588477 | FALSE | sativa | 2025 |
| ENV_2025_03_0048 | 0.00257732 | FALSE | sativa | 2025 |
| ENV_2025_06_0025 | 0.00257732 | FALSE | sativa | 2025 |
| ENV_2025_04_0857 | 0.00257732 | FALSE | sativa | 2025 |
| EUC_MS_276 | 0.00257732 | FALSE | sativa | 2022 |
| ENV_2025_03_0469 | 0.002566162 | FALSE | sativa | 2025 |
| ENV_2025_03_0245 | 0.002555005 | FALSE | sativa | 2025 |
| ENV_2025_04_0650 | 0.002543848 | FALSE | varia | 2025 |
| P03_EUC_MS_1055 | 0.002543848 | FALSE | sativa | 2022 |
| EUC_MS_057 | 0.002532691 | FALSE | sativa | 2022 |
| EUC_MS_1018 | 0.002510376 | FALSE | falcata | 2022 |
| ENV_2025_03_0249 | 0.002499219 | FALSE | sativa | 2025 |
| EUC_MS_164 | 0.002499219 | FALSE | sativa | 2022 |
| ENV_2025_06_0068 | 0.002488062 | FALSE | sativa | 2025 |
| EUC_MS_2226 | 0.002488062 | FALSE | sativa | 2022 |
| EUC_MS_253 | 0.002488062 | FALSE | sativa | 2022 |
| ENV_2025_03_0029 | 0.002476905 | FALSE | sativa | 2025 |
| ENV_2025_06_0043 | 0.002476905 | FALSE | sativa | 2025 |
| EUC_MS_054 | 0.002476905 | FALSE | sativa | 2022 |
| ENV_2025_04_0099 | 0.00245459 | FALSE | NA | 2025 |
| ENV_2025_04_0718 | 0.002421118 | FALSE | varia | 2025 |
| ENV_2025_04_0847 | 0.002421118 | FALSE | sativa | 2025 |
| ENV_2025_04_0158 | 0.002398804 | FALSE | sativa | 2025 |
| EUC_MS_216 | 0.002398804 | FALSE | sativa | 2022 |
| EUC_MS_222 | 0.002398804 | FALSE | sativa | 2022 |
| ENV_2025_03_0505 | 0.002387647 | FALSE | sativa | 2025 |
| ENV_2025_04_0375 | 0.002387647 | FALSE | sativa | 2025 |
| EUC_MS_279 | 0.002387647 | FALSE | sativa | 2022 |
| ENV_2025_06_0027 | 0.002376489 | FALSE | sativa | 2025 |
| EUC_MS_318 | 0.002365332 | FALSE | sativa | 2022 |
| ENV_2025_03_0441 | 0.002343018 | FALSE | sativa | 2025 |
| ENV_2025_06_0064 | 0.002331861 | FALSE | sativa | 2025 |
| ENV_2025_04_0082 | 0.002320703 | FALSE | falcata | 2025 |
| ENV_2025_03_0398 | 0.002309546 | FALSE | NA | 2025 |
| ENV_2025_04_0022 | 0.002309546 | FALSE | varia | 2025 |
| EUC_MS_288 | 0.002309546 | FALSE | sativa | 2022 |
| EUC_MS_061 | 0.002298389 | FALSE | sativa | 2022 |
| EUC_MS_137 | 0.002298389 | FALSE | sativa | 2022 |
| ENV_2025_03_0410 | 0.002287232 | FALSE | sativa | 2025 |
| ENV_2025_03_0446 | 0.002287232 | FALSE | sativa | 2025 |
| ENV_2025_03_0067 | 0.002276074 | FALSE | sativa | 2025 |
| ENV_2025_04_0202 | 0.002264917 | FALSE | sativa | 2025 |
| ENV_2025_03_0340 | 0.00225376 | FALSE | sativa | 2025 |
| ENV_2025_03_0246 | 0.002242603 | FALSE | sativa | 2025 |
| ENV_2025_04_0346 | 0.002242603 | FALSE | sativa | 2025 |
| ENV_2025_03_0567 | 0.002220288 | FALSE | sativa | 2025 |
| EUC_MS_0162 | 0.002220288 | FALSE | sativa | 2022 |

| code | missing_rate | excluded | taxon | batch |
|---|---|---|---|---|
| ENV_2025_03_0515 | 0.002209131 | FALSE | varia | 2025 |
| EUC_MS_2200 | 0.002209131 | FALSE | sativa | 2022 |
| EUC_MS_2236 | 0.002209131 | FALSE | sativa | 2022 |
| EUC_MS_232 | 0.002209131 | FALSE | sativa | 2022 |
| ENV_2025_04_0100 | 0.002186817 | FALSE | sativa | 2025 |
| ENV_2025_03_0559 | 0.002164502 | FALSE | sativa | 2025 |
| ENV_2025_04_0358 | 0.002164502 | FALSE | sativa | 2025 |
| ENV_2025_03_0336 | 0.002153345 | FALSE | sativa | 2025 |
| ENV_2025_03_0414 | 0.002153345 | FALSE | sativa | 2025 |
| ENV_2025_03_0438 | 0.002153345 | FALSE | sativa | 2025 |
| EUC_MS_209 | 0.002142188 | FALSE | sativa | 2022 |
| EUC_MS_228 | 0.002142188 | FALSE | sativa | 2022 |
| ENV_2025_03_0274 | 0.002119873 | FALSE | sativa | 2025 |
| ENV_2025_04_0844 | 0.002119873 | FALSE | sativa | 2025 |
| ENV_2025_04_0806 | 0.002108716 | FALSE | varia | 2025 |
| EUC_MS_217 | 0.002097559 | FALSE | sativa | 2022 |
| EUC_MS_2594 | 0.002097559 | FALSE | sativa | 2022 |
| EUC_MS_132 | 0.002086402 | FALSE | sativa | 2022 |
| ENV_2025_03_0169 | 0.002075244 | FALSE | sativa | 2025 |
| ENV_2025_04_0028 | 0.002030615 | FALSE | sativa | 2025 |
| ENV_2025_04_0246 | 0.002030615 | FALSE | sativa | 2025 |
| ENV_2025_04_0578 | 0.002030615 | FALSE | sativa | 2025 |
| EUC_MS_212 | 0.002030615 | FALSE | sativa | 2022 |
| ENV_2025_03_0088 | 0.002019458 | FALSE | sativa | 2025 |
| EUC_MS_243 | 0.002019458 | FALSE | sativa | 2022 |
| ENV_2025_03_0476 | 0.002008301 | FALSE | sativa | 2025 |
| ENV_2025_04_0477 | 0.001985987 | FALSE | sativa | 2025 |
| ENV_2025_06_0049 | 0.001974829 | FALSE | sativa | 2025 |
| ENV_2025_04_0580 | 0.001974829 | FALSE | sativa | 2025 |
| EUC_MS_2593 | 0.001952515 | FALSE | sativa | 2022 |
| ENV_2025_04_0086 | 0.0019302 | FALSE | sativa | 2025 |
| ENV_2025_03_0030 | 0.001919043 | FALSE | sativa | 2025 |
| EUC_MS_220 | 0.001919043 | FALSE | sativa | 2022 |
| ENV_2025_04_0475 | 0.001907886 | FALSE | sativa | 2025 |
| ENV_2025_03_0159 | 0.001896729 | FALSE | sativa | 2025 |
| ENV_2025_04_0049 | 0.001896729 | FALSE | sativa | 2025 |
| ENV_2025_04_0029 | 0.001885571 | FALSE | sativa | 2025 |
| ENV_2025_04_0360 | 0.001885571 | FALSE | sativa | 2025 |
| ENV_2025_06_0051 | 0.001863257 | FALSE | sativa | 2025 |
| ENV_2025_04_0094 | 0.001863257 | FALSE | sativa | 2025 |
| ENV_2025_04_0577 | 0.001863257 | FALSE | sativa | 2025 |
| EUC_MS_077 | 0.0018521 | FALSE | sativa | 2022 |
| EUC_MS_260 | 0.0018521 | FALSE | sativa | 2022 |
| EUC_MS_277 | 0.0018521 | FALSE | sativa | 2022 |
| ENV_2025_03_0108 | 0.001840943 | FALSE | NA | 2025 |
| ENV_2025_03_0155 | 0.001840943 | FALSE | sativa | 2025 |
| ENV_2025_04_0709 | 0.001840943 | FALSE | sativa | 2025 |
| EUC_MS_2237 | 0.001840943 | FALSE | sativa | 2022 |
| EUC_MS_245 | 0.001840943 | FALSE | sativa | 2022 |
| ENV_2025_03_0027 | 0.001829785 | FALSE | sativa | 2025 |

| code | missing_rate | excluded | taxon | batch |
| --- | --- | --- | --- | --- |
| ENV_2025_03_0124 | 0.001818628 | FALSE | sativa | 2025 |
| ENV_2025_03_0295 | 0.001818628 | FALSE | sativa | 2025 |
| ENV_2025_03_0565 | 0.001818628 | FALSE | sativa | 2025 |
| ENV_2025_04_0348 | 0.001818628 | FALSE | caerulea | 2025 |
| ENV_2025_04_0605 | 0.001807471 | FALSE | varia | 2025 |
| EUC_MS_112 | 0.001807471 | FALSE | sativa | 2022 |
| EUC_MS_2235 | 0.001796314 | FALSE | sativa | 2022 |
| EUC_MS_291 | 0.001796314 | FALSE | sativa | 2022 |
| EUC_MS_040 | 0.001785156 | FALSE | sativa | 2022 |
| ENV_2025_03_0099 | 0.001773999 | FALSE | sativa | 2025 |
| ENV_2025_03_0486 | 0.001773999 | FALSE | sativa | 2025 |
| ENV_2025_04_0373 | 0.001773999 | FALSE | sativa | 2025 |
| ENV_2025_04_0056 | 0.001762842 | FALSE | sativa | 2025 |
| ENV_2025_04_0357 | 0.001762842 | FALSE | sativa | 2025 |
| ENV_2025_04_0613 | 0.001762842 | FALSE | sativa | 2025 |
| ENV_2025_04_0329 | 0.001740528 | FALSE | caerulea | 2025 |
| EUC_MS_012 | 0.001740528 | FALSE | sativa | 2022 |
| EUC_MS_236 | 0.001740528 | FALSE | sativa | 2022 |
| EUC_MS_241 | 0.001740528 | FALSE | sativa | 2022 |
| ENV_2025_04_0156 | 0.00172937 | FALSE | varia | 2025 |
| ENV_2025_03_0167 | 0.001718213 | FALSE | sativa | 2025 |
| ENV_2025_03_0474 | 0.001718213 | FALSE | sativa | 2025 |
| ENV_2025_03_0136 | 0.001707056 | FALSE | sativa | 2025 |
| EUC_MS_050 | 0.001707056 | FALSE | sativa | 2022 |
| EUC_MS_339 | 0.001707056 | FALSE | sativa | 2022 |
| ENV_2025_03_0173 | 0.001695899 | FALSE | varia | 2025 |
| ENV_2025_03_0071 | 0.001684741 | FALSE | sativa | 2025 |
| ENV_2025_03_0323 | 0.001684741 | FALSE | sativa | 2025 |
| EUC_MS_361 | 0.001684741 | FALSE | sativa | 2022 |
| ENV_2025_03_0115 | 0.001673584 | FALSE | sativa | 2025 |
| ENV_2025_04_0154 | 0.001673584 | FALSE | varia | 2025 |
| EUC_MS_143 | 0.001673584 | FALSE | sativa | 2022 |
| EUC_MS_354 | 0.001673584 | FALSE | sativa | 2022 |
| ENV_2025_06_0052 | 0.001662427 | FALSE | sativa | 2025 |
| EUC_MS_286 | 0.001662427 | FALSE | sativa | 2022 |
| ENV_2025_03_0271 | 0.00165127 | FALSE | NA | 2025 |
| ENV_2025_03_0351 | 0.00165127 | FALSE | sativa | 2025 |
| ENV_2025_06_0053 | 0.00165127 | FALSE | sativa | 2025 |
| ENV_2025_04_0218 | 0.00165127 | FALSE | sativa | 2025 |
| ENV_2025_03_0305 | 0.001640112 | FALSE | sativa | 2025 |
| ENV_2025_03_0345 | 0.001640112 | FALSE | sativa | 2025 |
| ENV_2025_03_0377 | 0.001640112 | FALSE | sativa | 2025 |
| ENV_2025_03_0056 | 0.001628955 | FALSE | sativa | 2025 |
| ENV_2025_03_0255 | 0.001628955 | FALSE | sativa | 2025 |
| ENV_2025_06_0056 | 0.001617798 | FALSE | sativa | 2025 |
| EUC_MS_355 | 0.001617798 | FALSE | sativa | 2022 |
| ENV_2025_03_0346 | 0.001595484 | FALSE | sativa | 2025 |
| ENV_2025_03_0524 | 0.001584326 | FALSE | sativa | 2025 |
| ENV_2025_04_0147 | 0.001584326 | FALSE | sativa | 2025 |
| ENV_2025_03_0017 | 0.001573169 | FALSE | sativa | 2025 |

| code | missing_rate | excluded | taxon | batch |
|---|---|---|---|---|
| ENV_2025_03_0285 | 0.001573169 | FALSE | sativa | 2025 |
| EUC_MS_148 | 0.001573169 | FALSE | sativa | 2022 |
| ENV_2025_03_0001 | 0.001562012 | FALSE | sativa | 2025 |
| ENV_2025_03_0055 | 0.001562012 | FALSE | sativa | 2025 |
| EUC_MS_274 | 0.001562012 | FALSE | sativa | 2022 |
| ENV_2025_03_0049 | 0.001539697 | FALSE | sativa | 2025 |
| ENV_2025_03_0072 | 0.001539697 | FALSE | sativa | 2025 |
| ENV_2025_03_0090 | 0.001539697 | FALSE | sativa | 2025 |
| ENV_2025_03_0379 | 0.001539697 | FALSE | varia | 2025 |
| EUC_MS_224 | 0.001539697 | FALSE | sativa | 2022 |
| ENV_2025_04_0253 | 0.00152854 | FALSE | varia | 2025 |
| ENV_2025_04_0655 | 0.00152854 | FALSE | falcata | 2025 |
| ENV_2025_04_0236 | 0.001506226 | FALSE | varia | 2025 |
| ENV_2025_04_0610 | 0.001506226 | FALSE | sativa | 2025 |
| EUC_MS_2225 | 0.001495069 | FALSE | sativa | 2022 |
| ENV_2025_03_0326 | 0.001483911 | FALSE | sativa | 2025 |
| ENV_2025_04_0234 | 0.001472754 | FALSE | sativa | 2025 |
| ENV_2025_04_0581 | 0.001472754 | FALSE | sativa | 2025 |
| ENV_2025_04_0831 | 0.001472754 | FALSE | sativa | 2025 |
| EUC_MS_010 | 0.001472754 | FALSE | sativa | 2022 |
| EUC_MS_128 | 0.001472754 | FALSE | sativa | 2022 |
| EUC_MS_234 | 0.001472754 | FALSE | sativa | 2022 |
| EUC_MS_2590 | 0.001472754 | FALSE | sativa | 2022 |
| EUC_MS_2595 | 0.001472754 | FALSE | sativa | 2022 |
| ENV_2025_04_0235 | 0.001461597 | FALSE | sativa | 2025 |
| EUC_MS_176 | 0.001461597 | FALSE | sativa | 2022 |
| ENV_2025_04_0151 | 0.00145044 | FALSE | sativa | 2025 |
| P04_EUC_MS_1038 | 0.00145044 | FALSE | sativa | 2022 |
| EUC_MS_0055 | 0.00145044 | FALSE | sativa | 2022 |
| ENV_2025_04_0671 | 0.001428125 | FALSE | sativa | 2025 |
| ENV_2025_04_0145 | 0.001416968 | FALSE | varia | 2025 |
| ENV_2025_03_0324 | 0.001394653 | FALSE | sativa | 2025 |
| ENV_2025_04_0039 | 0.001394653 | FALSE | varia | 2025 |
| EUC_MS_211 | 0.001394653 | FALSE | sativa | 2022 |
| EUC_MS_2223 | 0.001394653 | FALSE | sativa | 2022 |
| EUC_MS_2592 | 0.001394653 | FALSE | sativa | 2022 |
| P01_EUC_MS_1034 | 0.001394653 | FALSE | sativa | 2022 |
| ENV_2025_03_0143 | 0.001383496 | FALSE | sativa | 2025 |
| ENV_2025_03_0338 | 0.001383496 | FALSE | sativa | 2025 |
| EUC_MS_262 | 0.001383496 | FALSE | sativa | 2022 |
| EUC_MS_0271 | 0.001383496 | FALSE | sativa | 2022 |
| ENV_2025_03_0038 | 0.001372339 | FALSE | sativa | 2025 |
| ENV_2025_04_0401 | 0.001372339 | FALSE | NA | 2025 |
| ENV_2025_04_0624 | 0.001372339 | FALSE | varia | 2025 |
| EUC_MS_0384 | 0.001372339 | FALSE | sativa | 2022 |
| EUC_MS_383 | 0.001361182 | FALSE | sativa | 2022 |
| P06_EUC_MS_1027 | 0.001361182 | FALSE | sativa | 2022 |
| ENV_2025_04_0670 | 0.001350025 | FALSE | sativa | 2025 |
| ENV_2025_03_0086 | 0.00132771 | FALSE | sativa | 2025 |
| ENV_2025_03_0107 | 0.00132771 | FALSE | sativa | 2025 |

| code | missing_rate | excluded | taxon | batch |
| --- | --- | --- | --- | --- |
| ENV_2025_03_0259 | 0.00132771 | FALSE | sativa | 2025 |
| ENV_2025_03_0296 | 0.00132771 | FALSE | sativa | 2025 |
| ENV_2025_03_0337 | 0.00132771 | FALSE | sativa | 2025 |
| ENV_2025_04_0034 | 0.00132771 | FALSE | falcata | 2025 |
| EUC_MS_154 | 0.00132771 | FALSE | sativa | 2022 |
| EUC_MS_171 | 0.00132771 | FALSE | sativa | 2022 |
| ENV_2025_03_0013 | 0.001316553 | FALSE | sativa | 2025 |
| ENV_2025_03_0146 | 0.001316553 | FALSE | sativa | 2025 |
| ENV_2025_03_0171 | 0.001316553 | FALSE | sativa | 2025 |
| ENV_2025_03_0247 | 0.001316553 | FALSE | sativa | 2025 |
| ENV_2025_03_0165 | 0.001305396 | FALSE | sativa | 2025 |
| ENV_2025_04_0794 | 0.001305396 | FALSE | sativa | 2025 |
| EUC_MS_172 | 0.001305396 | FALSE | sativa | 2022 |
| ENV_2025_03_0242 | 0.001294238 | FALSE | sativa | 2025 |
| ENV_2025_04_0522 | 0.001294238 | FALSE | falcata | 2025 |
| ENV_2025_03_0401 | 0.001283081 | FALSE | sativa | 2025 |
| ENV_2025_03_0514 | 0.001271924 | FALSE | sativa | 2025 |
| ENV_2025_03_0525 | 0.001271924 | FALSE | sativa | 2025 |
| ENV_2025_04_0371 | 0.001271924 | FALSE | sativa | 2025 |
| ENV_2025_04_0469 | 0.001271924 | FALSE | sativa | 2025 |
| ENV_2025_03_0490 | 0.001260767 | FALSE | sativa | 2025 |
| ENV_2025_04_0793 | 0.001260767 | FALSE | sativa | 2025 |
| ENV_2025_03_0026 | 0.001249609 | FALSE | sativa | 2025 |
| ENV_2025_04_0221 | 0.001249609 | FALSE | falcata | 2025 |
| ENV_2025_04_0228 | 0.001249609 | FALSE | varia | 2025 |
| ENV_2025_04_0609 | 0.001249609 | FALSE | sativa | 2025 |
| EUC_MS_384 | 0.001249609 | FALSE | sativa | 2022 |
| ENV_2025_03_0054 | 0.001238452 | FALSE | sativa | 2025 |
| ENV_2025_04_0356 | 0.001238452 | FALSE | sativa | 2025 |
| ENV_2025_04_0617 | 0.001238452 | FALSE | sativa | 2025 |
| EUC_MS_2211 | 0.001238452 | FALSE | sativa | 2022 |
| EUC_MS_0382 | 0.001238452 | FALSE | sativa | 2022 |
| P06_EUC_MS_1032 | 0.001238452 | FALSE | sativa | 2022 |
| ENV_2025_04_0140 | 0.001227295 | FALSE | varia | 2025 |
| P01_EUC_MS_1025 | 0.001227295 | FALSE | sativa | 2022 |
| ENV_2025_03_0022 | 0.001216138 | FALSE | sativa | 2025 |
| ENV_2025_04_0862 | 0.001216138 | FALSE | sativa | 2025 |
| ENV_2025_04_0085 | 0.001204981 | FALSE | sativa | 2025 |
| ENV_2025_03_0272 | 0.001193823 | FALSE | NA | 2025 |
| EUC_MS_039 | 0.001193823 | FALSE | sativa | 2022 |
| EUC_MS_166 | 0.001193823 | FALSE | sativa | 2022 |
| ENV_2025_03_0126 | 0.001182666 | FALSE | sativa | 2025 |
| EUC_MS_280 | 0.001182666 | FALSE | sativa | 2022 |
| ENV_2025_03_0104 | 0.001171509 | FALSE | sativa | 2025 |
| ENV_2025_04_0048 | 0.001171509 | FALSE | sativa | 2025 |
| ENV_2025_04_0301 | 0.001171509 | FALSE | varia | 2025 |
| ENV_2025_03_0011 | 0.001160352 | FALSE | sativa | 2025 |
| ENV_2025_03_0452 | 0.001160352 | FALSE | NA | 2025 |
| ENV_2025_04_0470 | 0.001160352 | FALSE | sativa | 2025 |
| EUC_MS_067 | 0.001160352 | FALSE | sativa | 2022 |

| code | missing_rate | excluded | taxon | batch |
|---|---|---|---|---|
| EUC_MS_071 | 0.001160352 | FALSE | sativa | 2022 |
| P04_EUC_MS_1033 | 0.001160352 | FALSE | sativa | 2022 |
| ENV_2025_03_0250 | 0.001149194 | FALSE | sativa | 2025 |
| ENV_2025_04_0345 | 0.001149194 | FALSE | sativa | 2025 |
| EUC_MS_347 | 0.001149194 | FALSE | sativa | 2022 |
| ENV_2025_03_0144 | 0.001138037 | FALSE | sativa | 2025 |
| ENV_2025_03_0309 | 0.001138037 | FALSE | sativa | 2025 |
| ENV_2025_03_0484 | 0.001138037 | FALSE | sativa | 2025 |
| ENV_2025_03_0523 | 0.001138037 | FALSE | sativa | 2025 |
| ENV_2025_04_0083 | 0.001138037 | FALSE | falcata | 2025 |
| EUC_MS_105 | 0.001138037 | FALSE | sativa | 2022 |
| ENV_2025_03_0035 | 0.00112688 | FALSE | sativa | 2025 |
| ENV_2025_03_0142 | 0.00112688 | FALSE | sativa | 2025 |
| ENV_2025_03_0262 | 0.001115723 | FALSE | sativa | 2025 |
| ENV_2025_03_0386 | 0.001115723 | FALSE | sativa | 2025 |
| ENV_2025_03_0576 | 0.001115723 | FALSE | NA | 2025 |
| ENV_2025_03_0031 | 0.001104566 | FALSE | sativa | 2025 |
| ENV_2025_03_0321 | 0.001104566 | FALSE | sativa | 2025 |
| ENV_2025_04_0248 | 0.001093408 | FALSE | sativa | 2025 |
| ENV_2025_04_0486 | 0.001093408 | FALSE | varia | 2025 |
| ENV_2025_03_0268 | 0.001082251 | FALSE | NA | 2025 |
| ENV_2025_04_0036 | 0.001082251 | FALSE | sativa | 2025 |
| ENV_2025_04_0040 | 0.001082251 | FALSE | sativa | 2025 |
| ENV_2025_04_0312 | 0.001082251 | FALSE | sativa | 2025 |
| EUC_MS_048 | 0.001082251 | FALSE | sativa | 2022 |
| ENV_2025_03_0175 | 0.001071094 | FALSE | sativa | 2025 |
| ENV_2025_03_0278 | 0.001071094 | FALSE | sativa | 2025 |
| ENV_2025_04_0805 | 0.001071094 | FALSE | sativa | 2025 |
| P10_EUC_MS_1051 | 0.001071094 | FALSE | sativa | 2022 |
| ENV_2025_03_0139 | 0.001059937 | FALSE | sativa | 2025 |
| ENV_2025_03_0352 | 0.001059937 | FALSE | sativa | 2025 |
| ENV_2025_06_0039 | 0.001059937 | FALSE | sativa | 2025 |
| ENV_2025_03_0089 | 0.001048779 | FALSE | sativa | 2025 |
| ENV_2025_03_0513 | 0.001048779 | FALSE | sativa | 2025 |
| ENV_2025_03_0141 | 0.001026465 | FALSE | sativa | 2025 |
| ENV_2025_04_0227 | 0.001026465 | FALSE | sativa | 2025 |
| ENV_2025_03_0192 | 0.001015308 | FALSE | NA | 2025 |
| ENV_2025_04_0347 | 0.001015308 | FALSE | sativa | 2025 |
| EUC_MS_046 | 0.001015308 | FALSE | sativa | 2022 |
| ENV_2025_03_0148 | 0.00100415 | FALSE | varia | 2025 |
| ENV_2025_03_0443 | 0.00100415 | FALSE | sativa | 2025 |
| ENV_2025_03_0478 | 0.00100415 | FALSE | sativa | 2025 |
| ENV_2025_04_0556 | 0.00100415 | FALSE | sativa | 2025 |
| ENV_2025_03_0186 | 0.000992993 | FALSE | NA | 2025 |
| ENV_2025_06_0070 | 0.000992993 | FALSE | sativa | 2025 |
| EUC_MS_337 | 0.000992993 | FALSE | sativa | 2022 |
| EUC_MS_156 | 0.000981836 | FALSE | sativa | 2022 |
| ENV_2025_03_0033 | 0.000970679 | FALSE | sativa | 2025 |
| ENV_2025_04_0608 | 0.000970679 | FALSE | sativa | 2025 |
| EUC_MS_2203 | 0.000970679 | FALSE | sativa | 2022 |

| code | missing_rate | excluded | taxon | batch |
| --- | --- | --- | --- | --- |
| EUC_MS_287 | 0.000970679 | FALSE | sativa | 2022 |
| ENV_2025_04_0832 | 0.000959522 | FALSE | sativa | 2025 |
| EUC_MS_047 | 0.000959522 | FALSE | sativa | 2022 |
| EUC_MS_275 | 0.000959522 | FALSE | sativa | 2022 |
| ENV_2025_03_0028 | 0.000948364 | FALSE | sativa | 2025 |
| ENV_2025_04_0667 | 0.000948364 | FALSE | varia | 2025 |
| EUC_MS_300 | 0.000948364 | FALSE | sativa | 2022 |
| EUC_MS_358 | 0.000948364 | FALSE | sativa | 2022 |
| ENV_2025_03_0520 | 0.000937207 | FALSE | sativa | 2025 |
| EUC_MS_397 | 0.000937207 | FALSE | sativa | 2022 |
| P04_EUC_MS_1061 | 0.000937207 | FALSE | sativa | 2022 |
| ENV_2025_03_0147 | 0.00092605 | FALSE | sativa | 2025 |
| ENV_2025_03_0007 | 0.000914893 | FALSE | sativa | 2025 |
| ENV_2025_03_0018 | 0.000914893 | FALSE | sativa | 2025 |
| ENV_2025_03_0526 | 0.000914893 | FALSE | sativa | 2025 |
| ENV_2025_03_0078 | 0.000903735 | FALSE | caerulea | 2025 |
| ENV_2025_03_0083 | 0.000903735 | FALSE | sativa | 2025 |
| ENV_2025_03_0191 | 0.000903735 | FALSE | NA | 2025 |
| ENV_2025_03_0445 | 0.000903735 | FALSE | sativa | 2025 |
| ENV_2025_04_0051 | 0.000903735 | FALSE | sativa | 2025 |
| EUC_MS_292 | 0.000903735 | FALSE | sativa | 2022 |
| EUC_MS_0133 | 0.000903735 | FALSE | sativa | 2022 |
| ENV_2025_03_0163 | 0.000892578 | FALSE | sativa | 2025 |
| ENV_2025_06_0055 | 0.000892578 | FALSE | sativa | 2025 |
| EUC_MS_115 | 0.000892578 | FALSE | sativa | 2022 |
| EUC_MS_2596 | 0.000892578 | FALSE | sativa | 2022 |
| EUC_MS_2608 | 0.000892578 | FALSE | sativa | 2022 |
| ENV_2025_03_0100 | 0.000881421 | FALSE | sativa | 2025 |
| EUC_MS_348 | 0.000881421 | FALSE | sativa | 2022 |
| EUC_MS_359 | 0.000881421 | FALSE | sativa | 2022 |
| ENV_2025_03_0050 | 0.000870264 | FALSE | sativa | 2025 |
| EUC_MS_273 | 0.000870264 | FALSE | sativa | 2022 |
| ENV_2025_03_0003 | 0.000859107 | FALSE | sativa | 2025 |
| ENV_2025_03_0378 | 0.000859107 | FALSE | sativa | 2025 |
| ENV_2025_03_0430 | 0.000859107 | FALSE | sativa | 2025 |
| EUC_MS_2583 | 0.000859107 | FALSE | sativa | 2022 |
| ENV_2025_03_0103 | 0.000847949 | FALSE | sativa | 2025 |
| P09_EUC_MS_1067 | 0.000847949 | FALSE | sativa | 2022 |
| ENV_2025_03_0408 | 0.000836792 | FALSE | sativa | 2025 |
| ENV_2025_03_0448 | 0.000836792 | FALSE | sativa | 2025 |
| ENV_2025_03_0341 | 0.000825635 | FALSE | sativa | 2025 |
| ENV_2025_04_0041 | 0.000825635 | FALSE | sativa | 2025 |
| EUC_MS_180 | 0.000825635 | FALSE | sativa | 2022 |
| EUC_MS_2232 | 0.000825635 | FALSE | sativa | 2022 |
| EUC_MS_235 | 0.000825635 | FALSE | sativa | 2022 |
| EUC_MS_367 | 0.000825635 | FALSE | sativa | 2022 |
| ENV_2025_03_0157 | 0.000814478 | FALSE | sativa | 2025 |
| ENV_2025_03_0181 | 0.000814478 | FALSE | sativa | 2025 |
| ENV_2025_04_0220 | 0.000814478 | FALSE | sativa | 2025 |
| EUC_MS_076 | 0.000814478 | FALSE | sativa | 2022 |

| code | missing_rate | excluded | taxon | batch |
|---|---|---|---|---|
| EUC_MS_2584 | 0.000814478 | FALSE | sativa | 2022 |
| ENV_2025_03_0187 | 0.00080332 | FALSE | NA | 2025 |
| EUC_MS_2192 | 0.00080332 | FALSE | sativa | 2022 |
| EUC_MS_393 | 0.00080332 | FALSE | sativa | 2022 |
| ENV_2025_03_0256 | 0.000781006 | FALSE | sativa | 2025 |
| EUC_MS_2212 | 0.000769849 | FALSE | sativa | 2022 |
| ENV_2025_04_0035 | 0.000758691 | FALSE | sativa | 2025 |
| ENV_2025_04_0354 | 0.000758691 | FALSE | sativa | 2025 |
| EUC_MS_074 | 0.000758691 | FALSE | sativa | 2022 |
| ENV_2025_03_0112 | 0.000747534 | FALSE | sativa | 2025 |
| ENV_2025_03_0571 | 0.000747534 | FALSE | NA | 2025 |
| ENV_2025_04_0622 | 0.000747534 | FALSE | varia | 2025 |
| EUC_MS_1027 | 0.000747534 | FALSE | sativa | 2022 |
| EUC_MS_161 | 0.000747534 | FALSE | sativa | 2022 |
| EUC_MS_371 | 0.000747534 | FALSE | sativa | 2022 |
| P08_EUC_MS_1027 | 0.000747534 | FALSE | sativa | 2022 |
| EUC_MS_0377 | 0.000747534 | FALSE | sativa | 2022 |
| ENV_2025_03_0023 | 0.000736377 | FALSE | sativa | 2025 |
| ENV_2025_03_0170 | 0.000736377 | FALSE | sativa | 2025 |
| ENV_2025_03_0434 | 0.000736377 | FALSE | sativa | 2025 |
| ENV_2025_03_0467 | 0.000736377 | FALSE | sativa | 2025 |
| ENV_2025_04_0403 | 0.000736377 | FALSE | sativa | 2025 |
| ENV_2025_04_0842 | 0.000736377 | FALSE | sativa | 2025 |
| EUC_MS_016 | 0.000736377 | FALSE | sativa | 2022 |
| EUC_MS_249 | 0.000736377 | FALSE | sativa | 2022 |
| ENV_2025_03_0325 | 0.00072522 | FALSE | sativa | 2025 |
| EUC_MS_0104 | 0.00072522 | FALSE | sativa | 2022 |
| P06_EUC_MS_1029 | 0.00072522 | FALSE | sativa | 2022 |
| ENV_2025_03_0006 | 0.000714063 | FALSE | sativa | 2025 |
| ENV_2025_04_0037 | 0.000714063 | FALSE | sativa | 2025 |
| ENV_2025_04_0054 | 0.000714063 | FALSE | sativa | 2025 |
| ENV_2025_04_0131 | 0.000714063 | FALSE | sativa | 2025 |
| EUC_MS_2604 | 0.000714063 | FALSE | sativa | 2022 |
| EUC_MS_298 | 0.000714063 | FALSE | sativa | 2022 |
| EUC_MS_0380 | 0.000714063 | FALSE | sativa | 2022 |
| ENV_2025_03_0014 | 0.000702905 | FALSE | sativa | 2025 |
| ENV_2025_03_0140 | 0.000702905 | FALSE | sativa | 2025 |
| ENV_2025_03_0152 | 0.000702905 | FALSE | sativa | 2025 |
| ENV_2025_03_0280 | 0.000702905 | FALSE | sativa | 2025 |
| ENV_2025_04_0713 | 0.000702905 | FALSE | sativa | 2025 |
| ENV_2025_04_0860 | 0.000702905 | FALSE | varia | 2025 |
| EUC_MS_159 | 0.000691748 | FALSE | sativa | 2022 |
| EUC_MS_399 | 0.000691748 | FALSE | sativa | 2022 |
| ENV_2025_03_0459 | 0.000680591 | FALSE | sativa | 2025 |
| ENV_2025_04_0652 | 0.000680591 | FALSE | falcata | 2025 |
| P10_EUC_MS_1050 | 0.000680591 | FALSE | sativa | 2022 |
| ENV_2025_03_0241 | 0.000669434 | FALSE | sativa | 2025 |
| ENV_2025_03_0248 | 0.000669434 | FALSE | sativa | 2025 |
| ENV_2025_03_0405 | 0.000669434 | FALSE | sativa | 2025 |
| EUC_MS_2205 | 0.000669434 | FALSE | sativa | 2022 |

| code | missing_rate | excluded | taxon | batch |
|---|---|---|---|---|
| EUC_MS_2581 | 0.000669434 | FALSE | sativa | 2022 |
| ENV_2025_03_0177 | 0.000658276 | FALSE | sativa | 2025 |
| ENV_2025_03_0276 | 0.000658276 | FALSE | sativa | 2025 |
| ENV_2025_03_0314 | 0.000658276 | FALSE | sativa | 2025 |
| ENV_2025_03_0342 | 0.000658276 | FALSE | sativa | 2025 |
| ENV_2025_03_0385 | 0.000658276 | FALSE | sativa | 2025 |
| ENV_2025_03_0502 | 0.000658276 | FALSE | sativa | 2025 |
| ENV_2025_04_0714 | 0.000658276 | FALSE | varia | 2025 |
| ENV_2025_03_0021 | 0.000647119 | FALSE | sativa | 2025 |
| P10_EUC_MS_1052 | 0.000647119 | FALSE | sativa | 2022 |
| ENV_2025_03_0420 | 0.000635962 | FALSE | sativa | 2025 |
| EUC_MS_066 | 0.000635962 | FALSE | sativa | 2022 |
| ENV_2025_03_0312 | 0.000624805 | FALSE | sativa | 2025 |
| ENV_2025_04_0233 | 0.000624805 | FALSE | sativa | 2025 |
| ENV_2025_04_0665 | 0.000624805 | FALSE | varia | 2025 |
| EUC_MS_2230 | 0.000624805 | FALSE | sativa | 2022 |
| EUC_MS_2605 | 0.000624805 | FALSE | sativa | 2022 |
| EUC_MS_351 | 0.000624805 | FALSE | sativa | 2022 |
| ENV_2025_04_0231 | 0.000613648 | FALSE | sativa | 2025 |
| ENV_2025_04_0466 | 0.000613648 | FALSE | sativa | 2025 |
| ENV_2025_03_0334 | 0.00060249 | FALSE | sativa | 2025 |
| ENV_2025_03_0522 | 0.00060249 | FALSE | sativa | 2025 |
| ENV_2025_04_0148 | 0.00060249 | FALSE | sativa | 2025 |
| EUC_MS_157 | 0.00060249 | FALSE | sativa | 2022 |
| EUC_MS_2582 | 0.00060249 | FALSE | sativa | 2022 |
| ENV_2025_03_0184 | 0.000591333 | FALSE | sativa | 2025 |
| ENV_2025_03_0433 | 0.000591333 | FALSE | sativa | 2025 |
| ENV_2025_03_0444 | 0.000591333 | FALSE | sativa | 2025 |
| ENV_2025_03_0510 | 0.000591333 | FALSE | sativa | 2025 |
| ENV_2025_04_0055 | 0.000591333 | FALSE | sativa | 2025 |
| EUC_MS_1026 | 0.000591333 | FALSE | sativa | 2022 |
| EUC_MS_197 | 0.000591333 | FALSE | sativa | 2022 |
| P08_EUC_MS_1026 | 0.000591333 | FALSE | sativa | 2022 |
| ENV_2025_03_0134 | 0.000580176 | FALSE | sativa | 2025 |
| ENV_2025_03_0135 | 0.000580176 | FALSE | sativa | 2025 |
| EUC_MS_196 | 0.000580176 | FALSE | sativa | 2022 |
| ENV_2025_03_0387 | 0.000569019 | FALSE | sativa | 2025 |
| ENV_2025_03_0557 | 0.000569019 | FALSE | sativa | 2025 |
| ENV_2025_03_0439 | 0.000557861 | FALSE | sativa | 2025 |
| ENV_2025_04_0243 | 0.000557861 | FALSE | sativa | 2025 |
| ENV_2025_04_0606 | 0.000557861 | FALSE | sativa | 2025 |
| ENV_2025_04_0861 | 0.000557861 | FALSE | sativa | 2025 |
| EUC_MS_2204 | 0.000557861 | FALSE | sativa | 2022 |
| EUC_MS_2228 | 0.000557861 | FALSE | sativa | 2022 |
| ENV_2025_03_0087 | 0.000546704 | FALSE | sativa | 2025 |
| ENV_2025_03_0130 | 0.000546704 | FALSE | sativa | 2025 |
| ENV_2025_03_0426 | 0.000546704 | FALSE | sativa | 2025 |
| EUC_MS_0121 | 0.000546704 | FALSE | sativa | 2022 |
| ENV_2025_03_0121 | 0.000535547 | FALSE | sativa | 2025 |
| ENV_2025_03_0566 | 0.000535547 | FALSE | sativa | 2025 |

| code | missing_rate | excluded | taxon | batch |
|---|---|---|---|---|
| EUC_MS_2598 | 0.000535547 | FALSE | sativa | 2022 |
| P04_EUC_MS_1040 | 0.000535547 | FALSE | sativa | 2022 |
| EUC_MS_341 | 0.000535547 | FALSE | sativa | 2022 |
| ENV_2025_03_0422 | 0.00052439 | FALSE | sativa | 2025 |
| ENV_2025_03_0464 | 0.00052439 | FALSE | sativa | 2025 |
| ENV_2025_03_0564 | 0.00052439 | FALSE | NA | 2025 |
| ENV_2025_04_0716 | 0.00052439 | FALSE | sativa | 2025 |
| P04_EUC_MS_1039 | 0.00052439 | FALSE | sativa | 2022 |
| ENV_2025_03_0179 | 0.000513232 | FALSE | sativa | 2025 |
| ENV_2025_03_0258 | 0.000513232 | FALSE | sativa | 2025 |
| ENV_2025_03_0415 | 0.000513232 | FALSE | sativa | 2025 |
| ENV_2025_03_0429 | 0.000513232 | FALSE | sativa | 2025 |
| ENV_2025_04_0845 | 0.000513232 | FALSE | sativa | 2025 |
| EUC_MS_062 | 0.000513232 | FALSE | sativa | 2022 |
| EUC_MS_2606 | 0.000513232 | FALSE | sativa | 2022 |
| EUC_MS_334 | 0.000513232 | FALSE | sativa | 2022 |
| EUC_MS_0111 | 0.000513232 | FALSE | sativa | 2022 |
| EUC_MS_0128 | 0.000513232 | FALSE | sativa | 2022 |
| ENV_2025_03_0158 | 0.000502075 | FALSE | sativa | 2025 |
| ENV_2025_03_0487 | 0.000502075 | FALSE | sativa | 2025 |
| ENV_2025_04_0664 | 0.000502075 | FALSE | sativa | 2025 |
| ENV_2025_04_0710 | 0.000502075 | FALSE | sativa | 2025 |
| EUC_MS_2198 | 0.000502075 | FALSE | sativa | 2022 |
| EUC_MS_345 | 0.000502075 | FALSE | sativa | 2022 |
| ENV_2025_03_0269 | 0.000490918 | FALSE | NA | 2025 |
| ENV_2025_03_0409 | 0.000490918 | FALSE | sativa | 2025 |
| EUC_MS_195 | 0.000490918 | FALSE | sativa | 2022 |
| EUC_MS_223 | 0.000490918 | FALSE | sativa | 2022 |
| EUC_MS_246 | 0.000490918 | FALSE | sativa | 2022 |
| ENV_2025_03_0019 | 0.000479761 | FALSE | sativa | 2025 |
| ENV_2025_03_0482 | 0.000479761 | FALSE | sativa | 2025 |
| ENV_2025_04_0795 | 0.000479761 | FALSE | sativa | 2025 |
| EUC_MS_009 | 0.000479761 | FALSE | sativa | 2022 |
| ENV_2025_03_0051 | 0.000468604 | FALSE | varia | 2025 |
| ENV_2025_03_0156 | 0.000468604 | FALSE | sativa | 2025 |
| ENV_2025_03_0264 | 0.000468604 | FALSE | sativa | 2025 |
| ENV_2025_04_0574 | 0.000468604 | FALSE | NA | 2025 |
| ENV_2025_04_0807 | 0.000468604 | FALSE | sativa | 2025 |
| EUC_MS_021 | 0.000468604 | FALSE | sativa | 2022 |
| EUC_MS_069 | 0.000468604 | FALSE | sativa | 2022 |
| EUC_MS_302 | 0.000468604 | FALSE | sativa | 2022 |
| ENV_2025_06_0069 | 0.000457446 | FALSE | sativa | 2025 |
| EUC_MS_080 | 0.000457446 | FALSE | sativa | 2022 |
| EUC_MS_289 | 0.000457446 | FALSE | sativa | 2022 |
| EUC_MS_332 | 0.000457446 | FALSE | sativa | 2022 |
| P04_EUC_MS_1060 | 0.000457446 | FALSE | sativa | 2022 |
| ENV_2025_03_0160 | 0.000446289 | FALSE | sativa | 2025 |
| ENV_2025_03_0432 | 0.000446289 | FALSE | sativa | 2025 |
| ENV_2025_03_0460 | 0.000446289 | FALSE | sativa | 2025 |
| ENV_2025_03_0463 | 0.000446289 | FALSE | sativa | 2025 |

| code | missing_rate | excluded | taxon | batch |
|---|---|---|---|---|
| EUC_MS_089 | 0.000446289 | FALSE | sativa | 2022 |
| EUC_MS_153 | 0.000446289 | FALSE | sativa | 2022 |
| EUC_MS_2231 | 0.000446289 | FALSE | sativa | 2022 |
| P10_EUC_MS_1056 | 0.000446289 | FALSE | sativa | 2022 |
| ENV_2025_03_0052 | 0.000435132 | FALSE | varia | 2025 |
| ENV_2025_04_0044 | 0.000435132 | FALSE | sativa | 2025 |
| ENV_2025_04_0649 | 0.000435132 | FALSE | sativa | 2025 |
| ENV_2025_04_0722 | 0.000435132 | FALSE | sativa | 2025 |
| EUC_MS_0061 | 0.000435132 | FALSE | sativa | 2022 |
| ENV_2025_03_0449 | 0.000423975 | FALSE | NA | 2025 |
| ENV_2025_03_0462 | 0.000423975 | FALSE | sativa | 2025 |
| ENV_2025_03_0569 | 0.000423975 | FALSE | NA | 2025 |
| EUC_MS_170 | 0.000423975 | FALSE | sativa | 2022 |
| EUC_MS_247 | 0.000423975 | FALSE | sativa | 2022 |
| EUC_MS_356 | 0.000423975 | FALSE | sativa | 2022 |
| ENV_2025_03_0183 | 0.000412817 | FALSE | sativa | 2025 |
| ENV_2025_03_0488 | 0.000412817 | FALSE | sativa | 2025 |
| ENV_2025_03_0503 | 0.000412817 | FALSE | sativa | 2025 |
| ENV_2025_03_0507 | 0.000412817 | FALSE | sativa | 2025 |
| ENV_2025_04_0359 | 0.000412817 | FALSE | falcata | 2025 |
| ENV_2025_03_0263 | 0.00040166 | FALSE | sativa | 2025 |
| EUC_MS_043 | 0.00040166 | FALSE | sativa | 2022 |
| EUC_MS_1032 | 0.00040166 | FALSE | sativa | 2022 |
| EUC_MS_1034 | 0.00040166 | FALSE | sativa | 2022 |
| EUC_MS_239 | 0.00040166 | FALSE | sativa | 2022 |
| P04_EUC_MS_1034 | 0.00040166 | FALSE | sativa | 2022 |
| P08_EUC_MS_1032 | 0.00040166 | FALSE | sativa | 2022 |
| EUC_MS_0252 | 0.00040166 | FALSE | sativa | 2022 |
| ENV_2025_03_0119 | 0.000390503 | FALSE | sativa | 2025 |
| ENV_2025_03_0558 | 0.000390503 | FALSE | sativa | 2025 |
| ENV_2025_04_0658 | 0.000390503 | FALSE | sativa | 2025 |
| EUC_MS_045 | 0.000390503 | FALSE | sativa | 2022 |
| EUC_MS_179 | 0.000390503 | FALSE | sativa | 2022 |
| EUC_MS_194 | 0.000390503 | FALSE | sativa | 2022 |
| EUC_MS_199 | 0.000390503 | FALSE | sativa | 2022 |
| EUC_MS_2591 | 0.000390503 | FALSE | sativa | 2022 |
| ENV_2025_03_0005 | 0.000379346 | FALSE | sativa | 2025 |
| ENV_2025_03_0010 | 0.000379346 | FALSE | sativa | 2025 |
| ENV_2025_03_0012 | 0.000379346 | FALSE | sativa | 2025 |
| ENV_2025_03_0024 | 0.000379346 | FALSE | sativa | 2025 |
| ENV_2025_03_0299 | 0.000379346 | FALSE | sativa | 2025 |
| ENV_2025_03_0517 | 0.000379346 | FALSE | sativa | 2025 |
| EUC_MS_295 | 0.000379346 | FALSE | sativa | 2022 |
| P04_EUC_MS_1035 | 0.000379346 | FALSE | sativa | 2022 |
| EUC_MS_1035 | 0.000379346 | FALSE | sativa | 2022 |
| ENV_2025_03_0161 | 0.000368189 | FALSE | sativa | 2025 |
| ENV_2025_03_0185 | 0.000368189 | FALSE | NA | 2025 |
| ENV_2025_03_0498 | 0.000368189 | FALSE | sativa | 2025 |
| ENV_2025_04_0024 | 0.000368189 | FALSE | sativa | 2025 |
| P10_EUC_MS_1054 | 0.000368189 | FALSE | sativa | 2022 |

| code | missing_rate | excluded | taxon | batch |
| --- | --- | --- | --- | --- |
| ENV_2025_03_0417 | 0.000357031 | FALSE | sativa | 2025 |
| EUC_MS_240 | 0.000357031 | FALSE | sativa | 2022 |
| EUC_MS_349 | 0.000357031 | FALSE | sativa | 2022 |
| P09_EUC_MS_1065 | 0.000357031 | FALSE | sativa | 2022 |
| ENV_2025_03_0110 | 0.000345874 | FALSE | sativa | 2025 |
| ENV_2025_03_0166 | 0.000345874 | FALSE | sativa | 2025 |
| ENV_2025_03_0307 | 0.000345874 | FALSE | sativa | 2025 |
| ENV_2025_03_0335 | 0.000345874 | FALSE | sativa | 2025 |
| ENV_2025_03_0349 | 0.000345874 | FALSE | sativa | 2025 |
| ENV_2025_03_0574 | 0.000345874 | FALSE | NA | 2025 |
| ENV_2025_04_0053 | 0.000345874 | FALSE | sativa | 2025 |
| ENV_2025_04_0353 | 0.000345874 | FALSE | sativa | 2025 |
| EUC_MS_183 | 0.000345874 | FALSE | sativa | 2022 |
| EUC_MS_2221 | 0.000345874 | FALSE | sativa | 2022 |
| EUC_MS_2222 | 0.000345874 | FALSE | sativa | 2022 |
| EUC_MS_2601 | 0.000345874 | FALSE | sativa | 2022 |
| P04_EUC_MS_1058 | 0.000345874 | FALSE | sativa | 2022 |
| P08_EUC_MS_1047 | 0.000345874 | FALSE | sativa | 2022 |
| ENV_2025_03_0137 | 0.000334717 | FALSE | sativa | 2025 |
| ENV_2025_03_0494 | 0.000334717 | FALSE | sativa | 2025 |
| ENV_2025_03_0563 | 0.000334717 | FALSE | NA | 2025 |
| EUC_MS_2195 | 0.000334717 | FALSE | sativa | 2022 |
| EUC_MS_2234 | 0.000334717 | FALSE | sativa | 2022 |
| EUC_MS_2602 | 0.000334717 | FALSE | sativa | 2022 |
| EUC_MS_0122 | 0.000334717 | FALSE | sativa | 2022 |
| ENV_2025_03_0306 | 0.00032356 | FALSE | sativa | 2025 |
| ENV_2025_03_0442 | 0.00032356 | FALSE | sativa | 2025 |
| ENV_2025_04_0343 | 0.00032356 | FALSE | sativa | 2025 |
| EUC_MS_144 | 0.00032356 | FALSE | sativa | 2022 |
| EUC_MS_160 | 0.00032356 | FALSE | sativa | 2022 |
| ENV_2025_03_0128 | 0.000312402 | FALSE | sativa | 2025 |
| ENV_2025_03_0427 | 0.000312402 | FALSE | sativa | 2025 |
| ENV_2025_03_0509 | 0.000312402 | FALSE | sativa | 2025 |
| ENV_2025_04_0570 | 0.000312402 | FALSE | sativa | 2025 |
| ENV_2025_04_0666 | 0.000312402 | FALSE | sativa | 2025 |
| EUC_MS_124 | 0.000312402 | FALSE | sativa | 2022 |
| EUC_MS_250 | 0.000312402 | FALSE | sativa | 2022 |
| EUC_MS_2600 | 0.000312402 | FALSE | sativa | 2022 |
| EUC_MS_344 | 0.000312402 | FALSE | sativa | 2022 |
| P10_EUC_MS_1053 | 0.000312402 | FALSE | sativa | 2022 |
| EUC_MS_191 | 0.000301245 | FALSE | sativa | 2022 |
| EUC_MS_290 | 0.000301245 | FALSE | sativa | 2022 |
| EUC_MS_389 | 0.000301245 | FALSE | sativa | 2022 |
| P04_EUC_MS_1057 | 0.000301245 | FALSE | sativa | 2022 |
| EUC_MS_0381 | 0.000301245 | FALSE | sativa | 2022 |
| ENV_2025_03_0133 | 0.000290088 | FALSE | sativa | 2025 |
| ENV_2025_03_0286 | 0.000290088 | FALSE | sativa | 2025 |
| ENV_2025_03_0320 | 0.000290088 | FALSE | sativa | 2025 |
| ENV_2025_03_0561 | 0.000290088 | FALSE | NA | 2025 |
| ENV_2025_04_0050 | 0.000290088 | FALSE | sativa | 2025 |

| code | missing_rate | excluded | taxon | batch |
|---|---|---|---|---|
| ENV_2025_04_0155 | 0.000290088 | FALSE | sativa | 2025 |
| ENV_2025_04_0654 | 0.000290088 | FALSE | varia | 2025 |
| EUC_MS_121 | 0.000290088 | FALSE | sativa | 2022 |
| EUC_MS_125 | 0.000290088 | FALSE | sativa | 2022 |
| EUC_MS_158 | 0.000290088 | FALSE | sativa | 2022 |
| EUC_MS_2588 | 0.000290088 | FALSE | sativa | 2022 |
| EUC_MS_299 | 0.000290088 | FALSE | sativa | 2022 |
| EUC_MS_374 | 0.000290088 | FALSE | sativa | 2022 |
| P04_EUC_MS_1036 | 0.000290088 | FALSE | sativa | 2022 |
| EUC_MS_1036 | 0.000290088 | FALSE | sativa | 2022 |
| ENV_2025_03_0105 | 0.000278931 | FALSE | sativa | 2025 |
| ENV_2025_03_0168 | 0.000278931 | FALSE | sativa | 2025 |
| ENV_2025_03_0394 | 0.000278931 | FALSE | sativa | 2025 |
| ENV_2025_03_0403 | 0.000278931 | FALSE | sativa | 2025 |
| ENV_2025_03_0440 | 0.000278931 | FALSE | sativa | 2025 |
| EUC_MS_031 | 0.000278931 | FALSE | sativa | 2022 |
| EUC_MS_134 | 0.000278931 | FALSE | sativa | 2022 |
| EUC_MS_218 | 0.000278931 | FALSE | sativa | 2022 |
| EUC_MS_293 | 0.000278931 | FALSE | sativa | 2022 |
| EUC_MS_366 | 0.000278931 | FALSE | sativa | 2022 |
| P04_EUC_MS_1064 | 0.000278931 | FALSE | sativa | 2022 |
| EUC_MS_0361 | 0.000278931 | FALSE | sativa | 2022 |
| ENV_2025_04_0643 | 0.000267773 | FALSE | sativa | 2025 |
| ENV_2025_04_0833 | 0.000267773 | FALSE | sativa | 2025 |
| EUC_MS_178 | 0.000267773 | FALSE | sativa | 2022 |
| EUC_MS_187 | 0.000267773 | FALSE | sativa | 2022 |
| ENV_2025_03_0113 | 0.000256616 | FALSE | sativa | 2025 |
| ENV_2025_03_0365 | 0.000256616 | FALSE | NA | 2025 |
| ENV_2025_03_0366 | 0.000256616 | FALSE | NA | 2025 |
| ENV_2025_03_0407 | 0.000256616 | FALSE | sativa | 2025 |
| ENV_2025_03_0477 | 0.000256616 | FALSE | sativa | 2025 |
| ENV_2025_04_0052 | 0.000256616 | FALSE | sativa | 2025 |
| ENV_2025_04_0592 | 0.000256616 | FALSE | varia | 2025 |
| ENV_2025_04_0715 | 0.000256616 | FALSE | sativa | 2025 |
| EUC_MS_141 | 0.000256616 | FALSE | sativa | 2022 |
| EUC_MS_368 | 0.000256616 | FALSE | sativa | 2022 |
| EUC_MS_0118 | 0.000256616 | FALSE | sativa | 2022 |
| ENV_2025_03_0037 | 0.000245459 | FALSE | sativa | 2025 |
| ENV_2025_03_0131 | 0.000245459 | FALSE | sativa | 2025 |
| ENV_2025_03_0260 | 0.000245459 | FALSE | sativa | 2025 |
| ENV_2025_04_0210 | 0.000245459 | FALSE | sativa | 2025 |
| ENV_2025_04_0250 | 0.000245459 | FALSE | sativa | 2025 |
| ENV_2025_04_0712 | 0.000245459 | FALSE | sativa | 2025 |
| ENV_2025_04_0721 | 0.000245459 | FALSE | sativa | 2025 |
| EUC_MS_2607 | 0.000245459 | FALSE | sativa | 2022 |
| EUC_MS_330 | 0.000245459 | FALSE | sativa | 2022 |
| EUC_MS_400 | 0.000245459 | FALSE | sativa | 2022 |
| P08_EUC_MS_1042 | 0.000245459 | FALSE | sativa | 2022 |
| ENV_2025_03_0122 | 0.000234302 | FALSE | sativa | 2025 |
| ENV_2025_03_0180 | 0.000234302 | FALSE | sativa | 2025 |

| code | missing_rate | excluded | taxon | batch |
| --- | --- | --- | --- | --- |
| ENV_2025_03_0483 | 0.000234302 | FALSE | sativa | 2025 |
| EUC_MS_072 | 0.000234302 | FALSE | sativa | 2022 |
| EUC_MS_073 | 0.000234302 | FALSE | sativa | 2022 |
| EUC_MS_296 | 0.000234302 | FALSE | sativa | 2022 |
| P04_EUC_MS_1059 | 0.000234302 | FALSE | sativa | 2022 |
| EUC_MS_0127 | 0.000234302 | FALSE | sativa | 2022 |
| ENV_2025_03_0106 | 0.000223145 | FALSE | sativa | 2025 |
| ENV_2025_03_0275 | 0.000223145 | FALSE | sativa | 2025 |
| ENV_2025_03_0406 | 0.000223145 | FALSE | sativa | 2025 |
| ENV_2025_03_0413 | 0.000223145 | FALSE | sativa | 2025 |
| ENV_2025_04_0239 | 0.000223145 | FALSE | sativa | 2025 |
| EUC_MS_092 | 0.000223145 | FALSE | sativa | 2022 |
| EUC_MS_189 | 0.000223145 | FALSE | sativa | 2022 |
| EUC_MS_0064 | 0.000223145 | FALSE | sativa | 2022 |
| ENV_2025_03_0164 | 0.000211987 | FALSE | sativa | 2025 |
| ENV_2025_03_0388 | 0.000211987 | FALSE | sativa | 2025 |
| ENV_2025_03_0527 | 0.000211987 | FALSE | sativa | 2025 |
| EUC_MS_079 | 0.000211987 | FALSE | sativa | 2022 |
| EUC_MS_083 | 0.000211987 | FALSE | sativa | 2022 |
| EUC_MS_095 | 0.000211987 | FALSE | sativa | 2022 |
| EUC_MS_225 | 0.000211987 | FALSE | sativa | 2022 |
| EUC_MS_282 | 0.000211987 | FALSE | sativa | 2022 |
| ENV_2025_03_0020 | 0.00020083 | FALSE | sativa | 2025 |
| ENV_2025_03_0118 | 0.00020083 | FALSE | sativa | 2025 |
| ENV_2025_03_0261 | 0.00020083 | FALSE | sativa | 2025 |
| ENV_2025_03_0391 | 0.00020083 | FALSE | sativa | 2025 |
| ENV_2025_04_0045 | 0.00020083 | FALSE | sativa | 2025 |
| ENV_2025_04_0090 | 0.00020083 | FALSE | NA | 2025 |
| EUC_MS_026 | 0.00020083 | FALSE | sativa | 2022 |
| EUC_MS_129 | 0.00020083 | FALSE | sativa | 2022 |
| EUC_MS_2224 | 0.00020083 | FALSE | sativa | 2022 |
| EUC_MS_0008 | 0.00020083 | FALSE | sativa | 2022 |
| EUC_MS_0152 | 0.00020083 | FALSE | sativa | 2022 |
| EUC_MS_340 | 0.00020083 | FALSE | sativa | 2022 |
| ENV_2025_03_0149 | 0.000189673 | FALSE | sativa | 2025 |
| ENV_2025_03_0182 | 0.000189673 | FALSE | sativa | 2025 |
| ENV_2025_03_0454 | 0.000189673 | FALSE | NA | 2025 |
| ENV_2025_03_0501 | 0.000189673 | FALSE | sativa | 2025 |
| ENV_2025_03_0555 | 0.000189673 | FALSE | sativa | 2025 |
| ENV_2025_03_0560 | 0.000189673 | FALSE | sativa | 2025 |
| ENV_2025_04_0121 | 0.000189673 | FALSE | varia | 2025 |
| ENV_2025_04_0214 | 0.000189673 | FALSE | sativa | 2025 |
| EUC_MS_022 | 0.000189673 | FALSE | sativa | 2022 |
| EUC_MS_027 | 0.000189673 | FALSE | sativa | 2022 |
| EUC_MS_2217 | 0.000189673 | FALSE | sativa | 2022 |
| EUC_MS_394 | 0.000189673 | FALSE | sativa | 2022 |
| P04_EUC_MS_1037 | 0.000189673 | FALSE | sativa | 2022 |
| EUC_MS_0383 | 0.000189673 | FALSE | sativa | 2022 |
| EUC_MS_1037 | 0.000189673 | FALSE | sativa | 2022 |
| ENV_2025_03_0097 | 0.000178516 | FALSE | sativa | 2025 |

| code | missing_rate | excluded | taxon | batch |
| --- | --- | --- | --- | --- |
| ENV_2025_03_0151 | 0.000178516 | FALSE | sativa | 2025 |
| ENV_2025_04_0027 | 0.000178516 | FALSE | sativa | 2025 |
| ENV_2025_04_0084 | 0.000178516 | FALSE | sativa | 2025 |
| ENV_2025_04_0834 | 0.000178516 | FALSE | sativa | 2025 |
| EUC_MS_147 | 0.000178516 | FALSE | sativa | 2022 |
| EUC_MS_336 | 0.000178516 | FALSE | sativa | 2022 |
| EUC_MS_0006 | 0.000178516 | FALSE | sativa | 2022 |
| EUC_MS_0057 | 0.000178516 | FALSE | sativa | 2022 |
| EUC_MS_0059 | 0.000178516 | FALSE | sativa | 2022 |
| ENV_2025_03_0114 | 0.000167358 | FALSE | sativa | 2025 |
| ENV_2025_03_0138 | 0.000167358 | FALSE | sativa | 2025 |
| ENV_2025_03_0178 | 0.000167358 | FALSE | sativa | 2025 |
| ENV_2025_03_0267 | 0.000167358 | FALSE | NA | 2025 |
| ENV_2025_03_0313 | 0.000167358 | FALSE | sativa | 2025 |
| ENV_2025_03_0348 | 0.000167358 | FALSE | sativa | 2025 |
| ENV_2025_03_0367 | 0.000167358 | FALSE | NA | 2025 |
| ENV_2025_03_0575 | 0.000167358 | FALSE | NA | 2025 |
| ENV_2025_04_0656 | 0.000167358 | FALSE | sativa | 2025 |
| EUC_MS_024 | 0.000167358 | FALSE | sativa | 2022 |
| EUC_MS_2210 | 0.000167358 | FALSE | sativa | 2022 |
| EUC_MS_2214 | 0.000167358 | FALSE | sativa | 2022 |
| EUC_MS_248 | 0.000167358 | FALSE | sativa | 2022 |
| EUC_MS_2603 | 0.000167358 | FALSE | sativa | 2022 |
| EUC_MS_329 | 0.000167358 | FALSE | sativa | 2022 |
| ENV_2025_03_0109 | 0.000156201 | FALSE | sativa | 2025 |
| ENV_2025_03_0310 | 0.000156201 | FALSE | sativa | 2025 |
| ENV_2025_03_0431 | 0.000156201 | FALSE | sativa | 2025 |
| ENV_2025_03_0568 | 0.000156201 | FALSE | sativa | 2025 |
| ENV_2025_04_0157 | 0.000156201 | FALSE | sativa | 2025 |
| ENV_2025_04_0660 | 0.000156201 | FALSE | sativa | 2025 |
| ENV_2025_04_0724 | 0.000156201 | FALSE | varia | 2025 |
| EUC_MS_087 | 0.000156201 | FALSE | sativa | 2022 |
| EUC_MS_184 | 0.000156201 | FALSE | sativa | 2022 |
| ENV_2025_03_0428 | 0.000145044 | FALSE | sativa | 2025 |
| EUC_MS_025 | 0.000145044 | FALSE | sativa | 2022 |
| EUC_MS_1033 | 0.000145044 | FALSE | sativa | 2022 |
| EUC_MS_2219 | 0.000145044 | FALSE | sativa | 2022 |
| EUC_MS_238 | 0.000145044 | FALSE | sativa | 2022 |
| EUC_MS_303 | 0.000145044 | FALSE | sativa | 2022 |
| P06_EUC_MS_1033 | 0.000145044 | FALSE | sativa | 2022 |
| ENV_2025_03_0303 | 0.000133887 | FALSE | sativa | 2025 |
| ENV_2025_03_0421 | 0.000133887 | FALSE | sativa | 2025 |
| ENV_2025_04_0489 | 0.000133887 | FALSE | NA | 2025 |
| EUC_MS_029 | 0.000133887 | FALSE | sativa | 2022 |
| EUC_MS_169 | 0.000133887 | FALSE | sativa | 2022 |
| EUC_MS_186 | 0.000133887 | FALSE | sativa | 2022 |
| EUC_MS_193 | 0.000133887 | FALSE | sativa | 2022 |
| EUC_MS_2209 | 0.000133887 | FALSE | sativa | 2022 |
| EUC_MS_2220 | 0.000133887 | FALSE | sativa | 2022 |
| P06_EUC_MS_1031 | 0.000133887 | FALSE | sativa | 2022 |

| code | missing_rate | excluded | taxon | batch |
|---|---|---|---|---|
| ENV_2025_03_0298 | 0.00012273 | FALSE | sativa | 2025 |
| ENV_2025_03_0390 | 0.00012273 | FALSE | sativa | 2025 |
| ENV_2025_03_0404 | 0.00012273 | FALSE | sativa | 2025 |
| ENV_2025_03_0418 | 0.00012273 | FALSE | sativa | 2025 |
| ENV_2025_03_0436 | 0.00012273 | FALSE | sativa | 2025 |
| ENV_2025_03_0519 | 0.00012273 | FALSE | sativa | 2025 |
| ENV_2025_06_0072 | 0.00012273 | FALSE | sativa | 2025 |
| EUC_MS_082 | 0.00012273 | FALSE | sativa | 2022 |
| EUC_MS_123 | 0.00012273 | FALSE | sativa | 2022 |
| EUC_MS_230 | 0.00012273 | FALSE | sativa | 2022 |
| P06_EUC_MS_1030 | 0.00012273 | FALSE | sativa | 2022 |
| ENV_2025_03_0270 | 0.000111572 | FALSE | NA | 2025 |
| ENV_2025_03_0308 | 0.000111572 | FALSE | sativa | 2025 |
| ENV_2025_03_0315 | 0.000111572 | FALSE | sativa | 2025 |
| ENV_2025_03_0368 | 0.000111572 | FALSE | NA | 2025 |
| ENV_2025_04_0659 | 0.000111572 | FALSE | sativa | 2025 |
| EUC_MS_049 | 0.000111572 | FALSE | sativa | 2022 |
| EUC_MS_051 | 0.000111572 | FALSE | sativa | 2022 |
| EUC_MS_052 | 0.000111572 | FALSE | sativa | 2022 |
| EUC_MS_090 | 0.000111572 | FALSE | sativa | 2022 |
| EUC_MS_151 | 0.000111572 | FALSE | sativa | 2022 |
| EUC_MS_173 | 0.000111572 | FALSE | sativa | 2022 |
| EUC_MS_2199 | 0.000111572 | FALSE | sativa | 2022 |
| EUC_MS_297 | 0.000111572 | FALSE | sativa | 2022 |
| EUC_MS_333 | 0.000111572 | FALSE | sativa | 2022 |
| EUC_MS_375 | 0.000111572 | FALSE | sativa | 2022 |
| ENV_2025_03_0101 | 0.000100415 | FALSE | sativa | 2025 |
| ENV_2025_03_0301 | 0.000100415 | FALSE | sativa | 2025 |
| ENV_2025_03_0389 | 0.000100415 | FALSE | sativa | 2025 |
| ENV_2025_03_0435 | 0.000100415 | FALSE | sativa | 2025 |
| ENV_2025_03_0493 | 0.000100415 | FALSE | sativa | 2025 |
| ENV_2025_03_0554 | 0.000100415 | FALSE | sativa | 2025 |
| EUC_MS_036 | 0.000100415 | FALSE | sativa | 2022 |
| EUC_MS_065 | 0.000100415 | FALSE | sativa | 2022 |
| EUC_MS_088 | 0.000100415 | FALSE | sativa | 2022 |
| EUC_MS_192 | 0.000100415 | FALSE | sativa | 2022 |
| EUC_MS_237 | 0.000100415 | FALSE | sativa | 2022 |
| EUC_MS_278 | 0.000100415 | FALSE | sativa | 2022 |
| EUC_MS_387 | 0.000100415 | FALSE | sativa | 2022 |
| P04_EUC_MS_1063 | 0.000100415 | FALSE | sativa | 2022 |
| EUC_MS_0056 | 0.000100415 | FALSE | sativa | 2022 |
| EUC_MS_0058 | 0.000100415 | FALSE | sativa | 2022 |
| EUC_MS_0346 | 0.000100415 | FALSE | sativa | 2022 |
| ENV_2025_03_0154 | 8.93E-05 | FALSE | sativa | 2025 |
| ENV_2025_03_0302 | 8.93E-05 | FALSE | sativa | 2025 |
| ENV_2025_03_0402 | 8.93E-05 | FALSE | sativa | 2025 |
| ENV_2025_03_0473 | 8.93E-05 | FALSE | sativa | 2025 |
| ENV_2025_03_0489 | 8.93E-05 | FALSE | sativa | 2025 |
| ENV_2025_03_0508 | 8.93E-05 | FALSE | sativa | 2025 |
| ENV_2025_03_0511 | 8.93E-05 | FALSE | sativa | 2025 |

| code | missing_rate | excluded | taxon | batch |
|---|---|---|---|---|
| EUC_MS_188 | 8.93E-05 | FALSE | sativa | 2022 |
| EUC_MS_200 | 8.93E-05 | FALSE | sativa | 2022 |
| EUC_MS_2218 | 8.93E-05 | FALSE | sativa | 2022 |
| EUC_MS_301 | 8.93E-05 | FALSE | sativa | 2022 |
| EUC_MS_335 | 8.93E-05 | FALSE | sativa | 2022 |
| EUC_MS_352 | 8.93E-05 | FALSE | sativa | 2022 |
| ENV_2025_03_0120 | 7.81E-05 | FALSE | sativa | 2025 |
| ENV_2025_03_0132 | 7.81E-05 | FALSE | sativa | 2025 |
| ENV_2025_03_0189 | 7.81E-05 | FALSE | NA | 2025 |
| ENV_2025_03_0327 | 7.81E-05 | FALSE | sativa | 2025 |
| ENV_2025_03_0492 | 7.81E-05 | FALSE | sativa | 2025 |
| ENV_2025_04_0663 | 7.81E-05 | FALSE | sativa | 2025 |
| ENV_2025_04_0723 | 7.81E-05 | FALSE | sativa | 2025 |
| EUC_MS_096 | 7.81E-05 | FALSE | sativa | 2022 |
| EUC_MS_1030 | 7.81E-05 | FALSE | sativa | 2022 |
| P08_EUC_MS_1030 | 7.81E-05 | FALSE | sativa | 2022 |
| P08_EUC_MS_1046 | 7.81E-05 | FALSE | sativa | 2022 |
| ENV_2025_03_0363 | 6.69E-05 | FALSE | NA | 2025 |
| ENV_2025_03_0461 | 6.69E-05 | FALSE | sativa | 2025 |
| ENV_2025_03_0516 | 6.69E-05 | FALSE | sativa | 2025 |
| ENV_2025_03_0528 | 6.69E-05 | FALSE | sativa | 2025 |
| ENV_2025_03_0573 | 6.69E-05 | FALSE | NA | 2025 |
| ENV_2025_04_0618 | 6.69E-05 | FALSE | sativa | 2025 |
| EUC_MS_078 | 6.69E-05 | FALSE | sativa | 2022 |
| EUC_MS_2207 | 6.69E-05 | FALSE | sativa | 2022 |
| EUC_MS_372 | 6.69E-05 | FALSE | sativa | 2022 |
| ENV_2025_03_0311 | 5.58E-05 | FALSE | sativa | 2025 |
| ENV_2025_03_0350 | 5.58E-05 | FALSE | sativa | 2025 |
| ENV_2025_03_0396 | 5.58E-05 | FALSE | sativa | 2025 |
| ENV_2025_03_0412 | 5.58E-05 | FALSE | sativa | 2025 |
| ENV_2025_04_0225 | 5.58E-05 | FALSE | sativa | 2025 |
| ENV_2025_04_0562 | 5.58E-05 | FALSE | NA | 2025 |
| EUC_MS_014 | 5.58E-05 | FALSE | sativa | 2022 |
| EUC_MS_075 | 5.58E-05 | FALSE | sativa | 2022 |
| EUC_MS_136 | 5.58E-05 | FALSE | sativa | 2022 |
| EUC_MS_146 | 5.58E-05 | FALSE | sativa | 2022 |
| EUC_MS_231 | 5.58E-05 | FALSE | sativa | 2022 |
| EUC_MS_350 | 5.58E-05 | FALSE | sativa | 2022 |
| EUC_MS_357 | 5.58E-05 | FALSE | sativa | 2022 |
| EUC_MS_396 | 5.58E-05 | FALSE | sativa | 2022 |
| P08_EUC_MS_1043 | 5.58E-05 | FALSE | sativa | 2022 |
| ENV_2025_03_0053 | 4.46E-05 | FALSE | sativa | 2025 |
| ENV_2025_03_0188 | 4.46E-05 | FALSE | NA | 2025 |
| ENV_2025_03_0361 | 4.46E-05 | FALSE | NA | 2025 |
| ENV_2025_03_0472 | 4.46E-05 | FALSE | sativa | 2025 |
| ENV_2025_03_0499 | 4.46E-05 | FALSE | sativa | 2025 |
| ENV_2025_04_0143 | 4.46E-05 | FALSE | sativa | 2025 |
| ENV_2025_04_0672 | 4.46E-05 | FALSE | sativa | 2025 |
| EUC_MS_032 | 4.46E-05 | FALSE | sativa | 2022 |
| EUC_MS_085 | 4.46E-05 | FALSE | sativa | 2022 |

| code | missing_rate | excluded | taxon | batch |
|---|---|---|---|---|
| EUC_MS_2196 | 4.46E-05 | FALSE | sativa | 2022 |
| EUC_MS_227 | 4.46E-05 | FALSE | sativa | 2022 |
| EUC_MS_392 | 4.46E-05 | FALSE | sativa | 2022 |
| ENV_2025_03_0117 | 3.35E-05 | FALSE | sativa | 2025 |
| ENV_2025_03_0284 | 3.35E-05 | FALSE | sativa | 2025 |
| ENV_2025_03_0319 | 3.35E-05 | FALSE | sativa | 2025 |
| ENV_2025_03_0362 | 3.35E-05 | FALSE | NA | 2025 |
| ENV_2025_03_0364 | 3.35E-05 | FALSE | NA | 2025 |
| ENV_2025_03_0392 | 3.35E-05 | FALSE | sativa | 2025 |
| ENV_2025_03_0399 | 3.35E-05 | FALSE | sativa | 2025 |
| ENV_2025_03_0423 | 3.35E-05 | FALSE | sativa | 2025 |
| ENV_2025_03_0425 | 3.35E-05 | FALSE | sativa | 2025 |
| ENV_2025_03_0479 | 3.35E-05 | FALSE | sativa | 2025 |
| ENV_2025_03_0504 | 3.35E-05 | FALSE | sativa | 2025 |
| ENV_2025_03_0512 | 3.35E-05 | FALSE | sativa | 2025 |
| EUC_MS_093 | 3.35E-05 | FALSE | sativa | 2022 |
| EUC_MS_127 | 3.35E-05 | FALSE | sativa | 2022 |
| EUC_MS_140 | 3.35E-05 | FALSE | sativa | 2022 |
| EUC_MS_175 | 3.35E-05 | FALSE | sativa | 2022 |
| EUC_MS_185 | 3.35E-05 | FALSE | sativa | 2022 |
| EUC_MS_198 | 3.35E-05 | FALSE | sativa | 2022 |
| EUC_MS_2201 | 3.35E-05 | FALSE | sativa | 2022 |
| EUC_MS_2202 | 3.35E-05 | FALSE | sativa | 2022 |
| EUC_MS_2208 | 3.35E-05 | FALSE | sativa | 2022 |
| EUC_MS_233 | 3.35E-05 | FALSE | sativa | 2022 |
| EUC_MS_360 | 3.35E-05 | FALSE | sativa | 2022 |
| P08_EUC_MS_1048 | 3.35E-05 | FALSE | sativa | 2022 |
| EUC_MS_0385 | 3.35E-05 | FALSE | sativa | 2022 |
| ENV_2025_03_0098 | 2.23E-05 | FALSE | sativa | 2025 |
| ENV_2025_03_0400 | 2.23E-05 | FALSE | sativa | 2025 |
| ENV_2025_03_0495 | 2.23E-05 | FALSE | sativa | 2025 |
| ENV_2025_03_0500 | 2.23E-05 | FALSE | sativa | 2025 |
| ENV_2025_04_0573 | 2.23E-05 | FALSE | NA | 2025 |
| P08_EUC_MS_1041 | 2.23E-05 | FALSE | sativa | 2022 |
| ENV_2025_03_0111 | 1.12E-05 | FALSE | sativa | 2025 |
| ENV_2025_03_0453 | 1.12E-05 | FALSE | NA | 2025 |
| ENV_2025_04_0591 | 1.12E-05 | FALSE | sativa | 2025 |
| EUC_MS_1031 | 1.12E-05 | FALSE | sativa | 2022 |
| EUC_MS_181 | 1.12E-05 | FALSE | sativa | 2022 |
| EUC_MS_182 | 1.12E-05 | FALSE | sativa | 2022 |
| EUC_MS_2194 | 1.12E-05 | FALSE | sativa | 2022 |
| EUC_MS_283 | 1.12E-05 | FALSE | sativa | 2022 |
| EUC_MS_388 | 1.12E-05 | FALSE | sativa | 2022 |
| P08_EUC_MS_1031 | 1.12E-05 | FALSE | sativa | 2022 |
| EUC_MS_0084 | 1.12E-05 | FALSE | sativa | 2022 |
| ENV_2025_03_0015 | 0 | FALSE | sativa | 2025 |
| ENV_2025_03_0102 | 0 | FALSE | sativa | 2025 |
| ENV_2025_03_0150 | 0 | FALSE | sativa | 2025 |
| ENV_2025_03_0297 | 0 | FALSE | sativa | 2025 |
| ENV_2025_03_0300 | 0 | FALSE | sativa | 2025 |

| code | missing_rate | excluded | taxon | batch |
|---|---|---|---|---|
| ENV_2025_03_0304 | 0 | FALSE | sativa | 2025 |
| ENV_2025_03_0316 | 0 | FALSE | sativa | 2025 |
| ENV_2025_03_0317 | 0 | FALSE | sativa | 2025 |
| ENV_2025_03_0318 | 0 | FALSE | sativa | 2025 |
| ENV_2025_03_0322 | 0 | FALSE | sativa | 2025 |
| ENV_2025_03_0332 | 0 | FALSE | sativa | 2025 |
| ENV_2025_03_0333 | 0 | FALSE | sativa | 2025 |
| ENV_2025_03_0393 | 0 | FALSE | sativa | 2025 |
| ENV_2025_03_0395 | 0 | FALSE | sativa | 2025 |
| ENV_2025_03_0397 | 0 | FALSE | sativa | 2025 |
| ENV_2025_03_0411 | 0 | FALSE | sativa | 2025 |
| ENV_2025_03_0416 | 0 | FALSE | sativa | 2025 |
| ENV_2025_03_0424 | 0 | FALSE | sativa | 2025 |
| ENV_2025_03_0450 | 0 | FALSE | NA | 2025 |
| ENV_2025_03_0451 | 0 | FALSE | NA | 2025 |
| ENV_2025_03_0455 | 0 | FALSE | NA | 2025 |
| ENV_2025_03_0456 | 0 | FALSE | NA | 2025 |
| ENV_2025_03_0465 | 0 | FALSE | sativa | 2025 |
| ENV_2025_03_0485 | 0 | FALSE | sativa | 2025 |
| ENV_2025_03_0491 | 0 | FALSE | sativa | 2025 |
| ENV_2025_03_0496 | 0 | FALSE | sativa | 2025 |
| ENV_2025_03_0497 | 0 | FALSE | sativa | 2025 |
| ENV_2025_03_0506 | 0 | FALSE | sativa | 2025 |
| ENV_2025_03_0518 | 0 | FALSE | sativa | 2025 |
| ENV_2025_03_0556 | 0 | FALSE | varia | 2025 |
| ENV_2025_03_0562 | 0 | FALSE | NA | 2025 |
| ENV_2025_03_0570 | 0 | FALSE | NA | 2025 |
| ENV_2025_03_0572 | 0 | FALSE | NA | 2025 |
| ENV_2025_04_0240 | 0 | FALSE | sativa | 2025 |
| ENV_2025_04_0590 | 0 | FALSE | sativa | 2025 |
| ENV_2025_04_0620 | 0 | FALSE | varia | 2025 |
| EUC_MS_023 | 0 | FALSE | sativa | 2022 |
| EUC_MS_030 | 0 | FALSE | sativa | 2022 |
| EUC_MS_038 | 0 | FALSE | sativa | 2022 |
| EUC_MS_041 | 0 | FALSE | sativa | 2022 |
| EUC_MS_042 | 0 | FALSE | sativa | 2022 |
| EUC_MS_081 | 0 | FALSE | sativa | 2022 |
| EUC_MS_086 | 0 | FALSE | sativa | 2022 |
| EUC_MS_091 | 0 | FALSE | sativa | 2022 |
| EUC_MS_094 | 0 | FALSE | sativa | 2022 |
| EUC_MS_142 | 0 | FALSE | sativa | 2022 |
| EUC_MS_145 | 0 | FALSE | sativa | 2022 |
| EUC_MS_190 | 0 | FALSE | sativa | 2022 |
| EUC_MS_2206 | 0 | FALSE | sativa | 2022 |
| EUC_MS_2215 | 0 | FALSE | sativa | 2022 |
| EUC_MS_2216 | 0 | FALSE | sativa | 2022 |
| EUC_MS_2233 | 0 | FALSE | sativa | 2022 |
| EUC_MS_226 | 0 | FALSE | sativa | 2022 |
| EUC_MS_229 | 0 | FALSE | sativa | 2022 |
| EUC_MS_2599 | 0 | FALSE | sativa | 2022 |

| code | missing_rate | excluded | taxon | batch |
| --- | --- | --- | --- | --- |
| EUC_MS_281 | 0 | FALSE | sativa | 2022 |
| EUC_MS_304 | 0 | FALSE | sativa | 2022 |
| EUC_MS_331 | 0 | FALSE | sativa | 2022 |
| EUC_MS_343 | 0 | FALSE | sativa | 2022 |
| EUC_MS_369 | 0 | FALSE | sativa | 2022 |
| EUC_MS_373 | 0 | FALSE | sativa | 2022 |
| EUC_MS_390 | 0 | FALSE | sativa | 2022 |
| EUC_MS_391 | 0 | FALSE | sativa | 2022 |
| EUC_MS_395 | 0 | FALSE | sativa | 2022 |
| EUC_MS_398 | 0 | FALSE | sativa | 2022 |
| P08_EUC_MS_1044 | 0 | FALSE | sativa | 2022 |
| P08_EUC_MS_1045 | 0 | FALSE | sativa | 2022 |
| EUC_MS_0062 | 0 | FALSE | sativa | 2022 |
| EUC_MS_0110 | 0 | FALSE | sativa | 2022 |
| EUC_MS_0126 | 0 | FALSE | sativa | 2022 |
| EUC_MS_0362 | 0 | FALSE | sativa | 2022 |
| EUC_MS_0376 | 0 | FALSE | sativa | 2022 |
