## Supplementary figures for "Resolving the evolution of the *Medicago sativa* complex and the origin of alfalfa domestication"


**Table of Contents:**



| Figure | Page |
| --- | --- |
| **Supplementary Fig. 1 \|** Genetic structure of confirmed cytotypes within *falcata* and *varia*. | 1 |
| **Supplementary Fig. 2 \|** Selection and assessment of the optimal number of migration edges in TreeMix for the *M. sativa* complex. | 1 |
| **Supplementary Fig. 3 \|** Alternative demographic models tested for the *M. sativa* complex. | 2 |
| **Supplementary Fig. 4 \|** Comparison of demographic models for the *M. sativa* complex. | 3 |
| **Supplementary Fig. 5 \|** Model fit of the best-supported demographic model for the *M. sativa* complex. | 4 |
| **Supplementary Fig. 6 \|** Bayesian information criterion used to assess the number of genetic clusters within the *M. sativa* complex. | 5 |
| **Supplementary Fig. 7 \|** Alternative demographic models tested for wild *sativa* clusters. | 6 |
| **Supplementary Fig. 8 \|** Comparison of demographic models for wild *sativa* clusters. | 7 |
| **Supplementary Fig. 9 \|** Model fit of the best-supported demographic model for wild *sativa* clusters. | 7 |
| **Supplementary Fig. 10 \|** Alternative demographic models tested for the origin of cultivated *sativa*. | 8 |
| **Supplementary Fig. 11 \|** Model fit of the best-supported demographic model for the origin of cultivated *sativa*. | 9 |
| **Supplementary Fig. 12 \|** Selection and assessment of the optimal number of migration edges in TreeMix among DAPC-defined clusters. | 10 |
| **Supplementary Fig. 13 \|** Genotyping quality control across batches. | 10 |
| **Supplementary Fig. 14 \|** Linkage disequilibrium (LD) decay across the eight chromosomes of *M. sativa* accessions. | 11 |

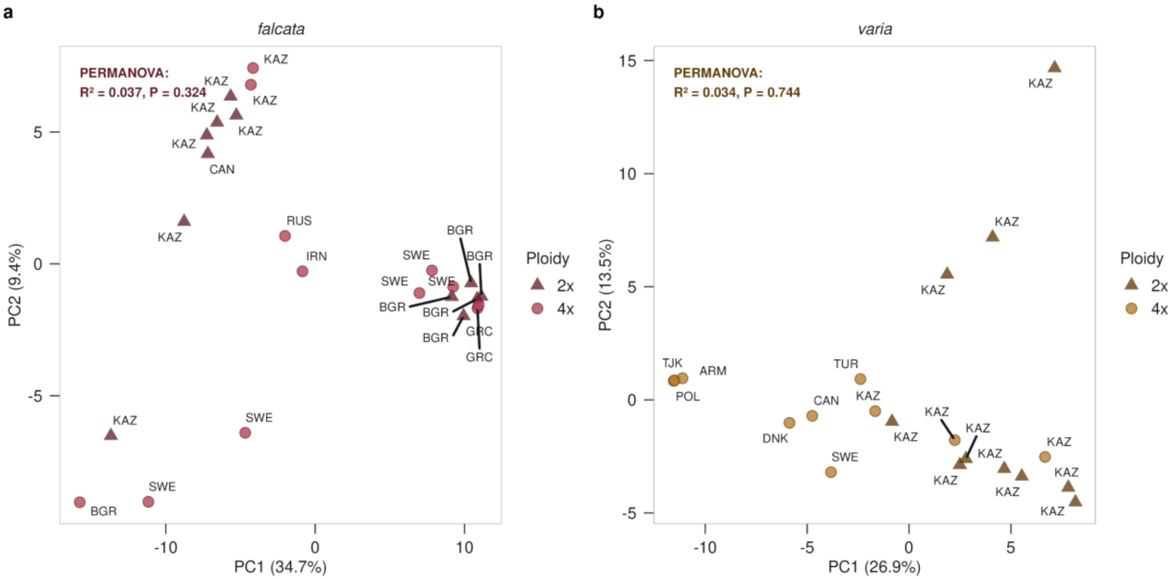



**Supplementary Fig. 1 | Genetic structure of confirmed cytotypes within *falcata* and *varia*.** Principal component analysis (PCA) of genome-wide genetic variation based on LD-pruned SNPs among accessions with cytometrically confirmed ploidy. **a**, *falcata* (n = 25); **b**, *varia* (n = 20). In both panels, point shapes indicate ploidy level, and labels indicate the country of origin recorded in passport data. PERMANOVA results indicate the proportion of genetic variation associated with ploidy, with corresponding permutation-based $P$ values.

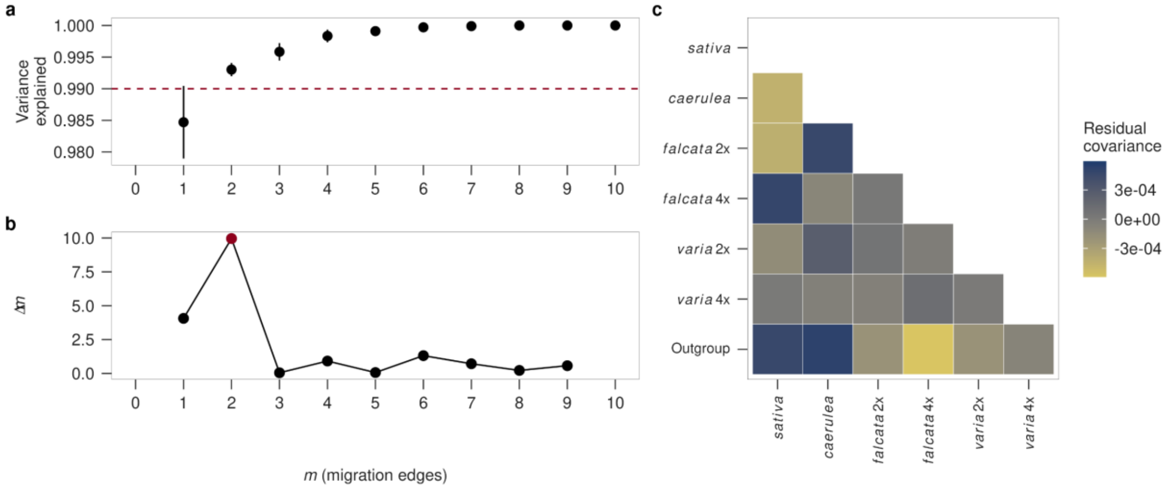



**Supplementary Fig. 2 | Selection and assessment of the optimal number of migration edges in TreeMix for the *Medicago sativa* complex.** **a**, Mean proportion of variance in the observed relatedness matrix explained by the model ± standard deviation; the dashed red line indicates a 0.99 variance threshold. **b**, Evanno-like statistic $\Delta m$, defined as the absolute value of the second-order rate of change in log-likelihood divided by the standard deviation across replicates. The red point indicates the selected optimal value of $m = 2$, corresponding to the maximum $\Delta m$ and 99.3% of variance explained. **c,** Residual covariance matrix for the TreeMix model with two migration edges. Positive residuals indicate population pairs for which the model underestimates the observed covariance, whereas negative residuals indicate pairs for which the model overestimates the observed covariance. *Medicago radiata* was used as the outgroup.

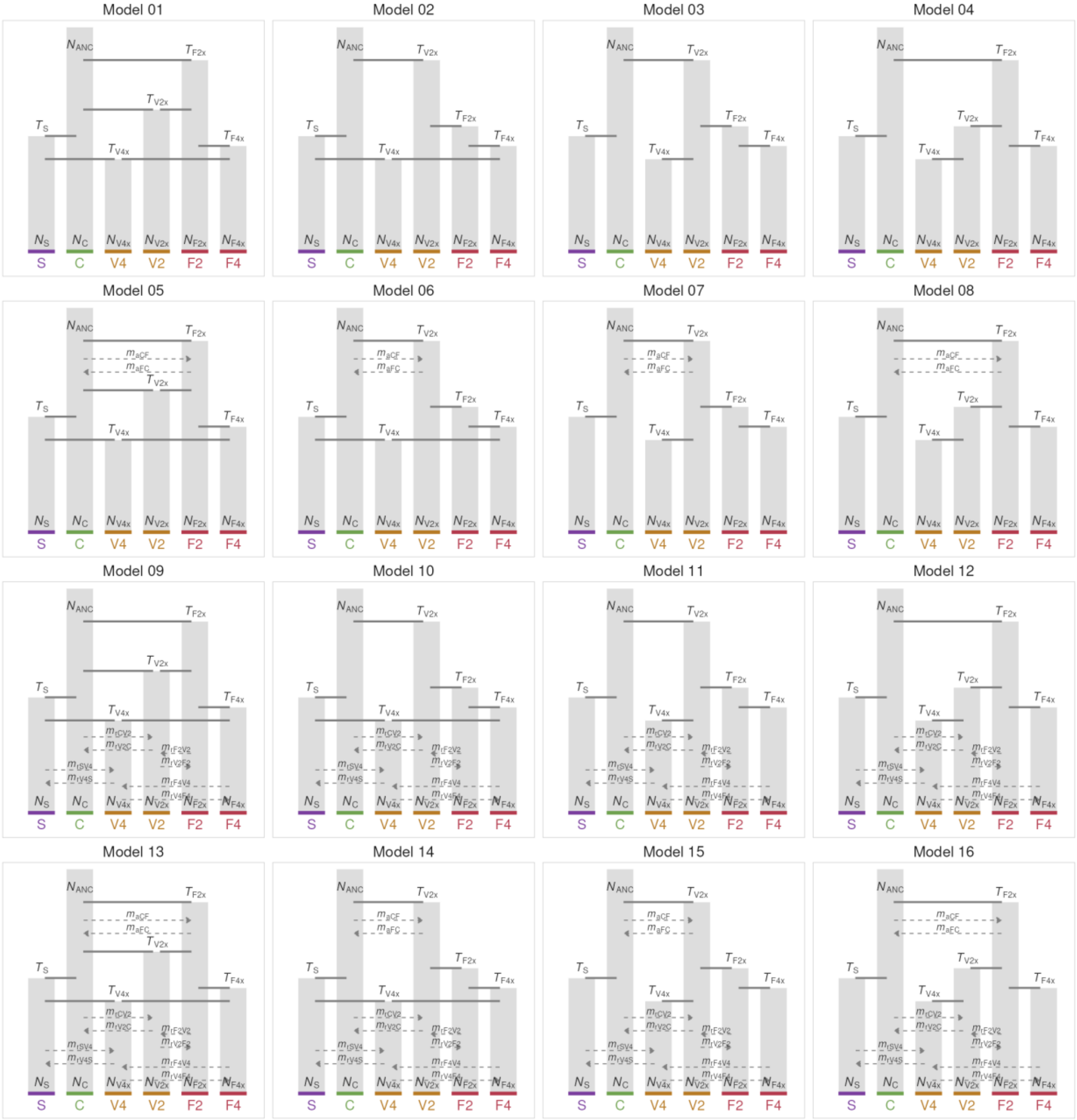


**Supplementary Fig. 3 | Alternative demographic models tested for the *Medicago sativa* complex.** Each panel illustrates one of the 16 demographic models evaluated using fastsimcoal2. Models combine four alternative evolutionary scenarios (columns) with four gene-flow regimes (rows): no gene flow, ancestral gene flow, recent gene flow, or both ancestral and recent gene flow. All models include the same six present-day lineages: *sativa* (S), *caerulea* (C), diploid and tetraploid *varia* (V2x and V4x), and diploid and tetraploid *falcata* (F2x and F4x), but differ in their branching relationships, the occurrence of hybrid-origin events, and the timing of gene flow. Demographic history runs from the present (bottom) to the past (top). Horizontal solid lines connect lineages at divergence or hybrid-origin events, whereas dashed arrows indicate gene flow. Vertical positions reflect only the relative ordering of demographic events and are not drawn to temporal scale. $N_S$, $N_C$, $N_{V2x}$, $N_{V4x}$, $N_{F2x}$ and $N_{F4x}$ denote effective population sizes of extant lineages, and $N_{ANC}$ denotes ancestral population size. $T_S$, $T_{V2x}$, $T_{V4x}$, $T_{F2x}$ and $T_{F4x}$ denote divergence or lineage-origin times. Gene-flow parameters $m_r$ and $m_a$ denote recent and ancestral gene-flow rates, respectively, with subscripts indicating donor and recipient lineages.

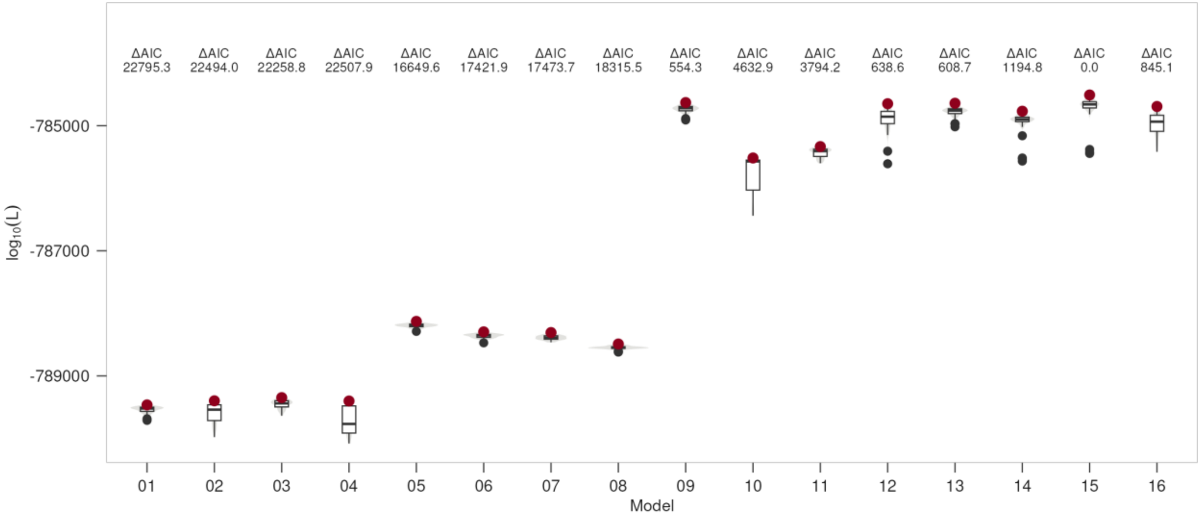


**Supplementary Fig. 4 | Comparison of demographic models for the *Medicago sativa* complex based on composite likelihood and Akaike Information Criterion (AIC).** Distribution of maximum composite log-likelihoods [$\log_{10}(L)$] across 50 independent optimization replicates for each demographic model. Violin plots show the full distribution of likelihood values obtained from replicates initialized with random parameter values, and boxplots indicate the median and interquartile range. Red points denote the best maximum-likelihood replicate retained for each model. Values above each model indicate the ΔAIC calculated from the best-fitting replicate, with lower values indicating greater model support.

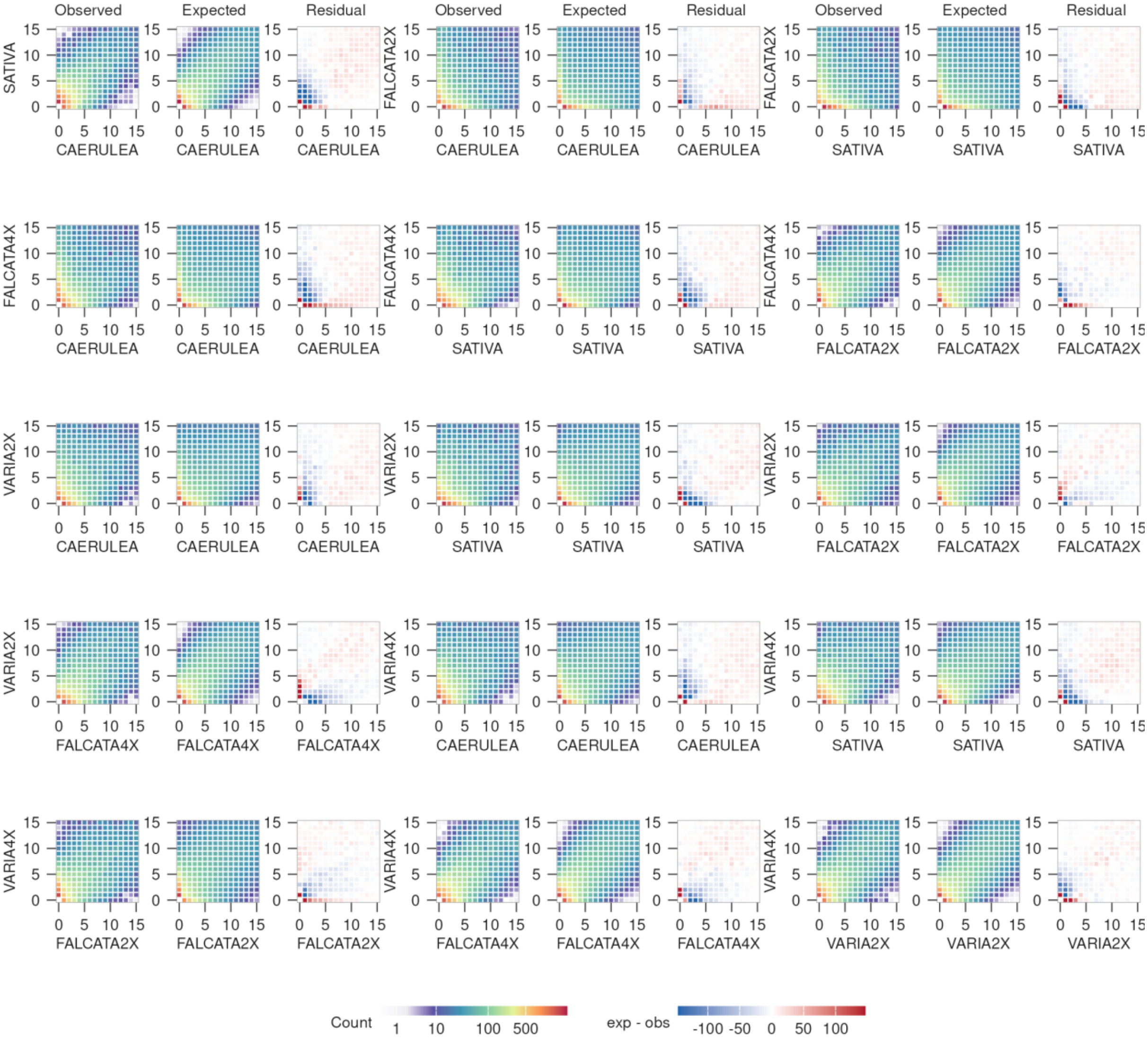


**Supplementary Fig. 5 | Model fit of the best-supported demographic model for the *Medicago sativa* complex.** Observed and expected folded pairwise joint site-frequency spectra for the 15 pairwise comparisons among the six extant lineages. Each observed spectrum is shown alongside the corresponding spectrum expected under the maximum-likelihood parameter estimates of the best-supported demographic model, together with the residuals (expected − observed). Three population pairs are displayed per row. Colors indicate SNP counts, shown as $\log_{10}$ (count + 1), on a common scale across observed and expected spectra. Residuals are shown on a common diverging scale centered at zero. For visualization, both frequency axes are truncated at an allele count of 15.

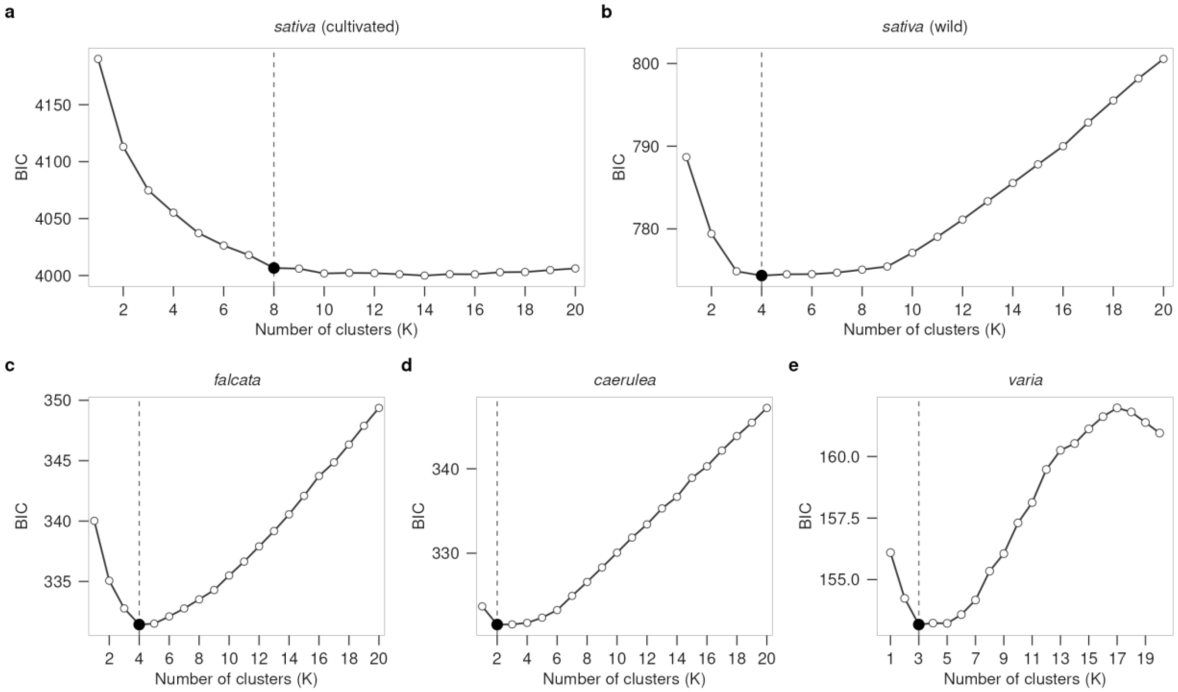


**Supplementary Fig. 6 | Bayesian information criterion used to assess the number of genetic clusters within the *Medicago sativa* complex.** Bayesian information criterion (BIC) values for K = 1–20 clusters inferred by k-means clustering in **a**, cultivated *sativa*; **b**, wild *sativa*; **c**, *falcata*; **d**, *caerulea*; and **e**, *varia*. Filled circles and dashed vertical lines indicate the number of clusters retained for subsequent DAPC analyses (K = 8, 4, 4, 2 and 3, respectively). For cultivated *sativa*, K = 8 was retained as a parsimonious solution despite lower absolute BIC values at larger K, because improvements beyond K = 8 were limited and the retained solution captured the major genetic structure while avoiding over-partitioning.

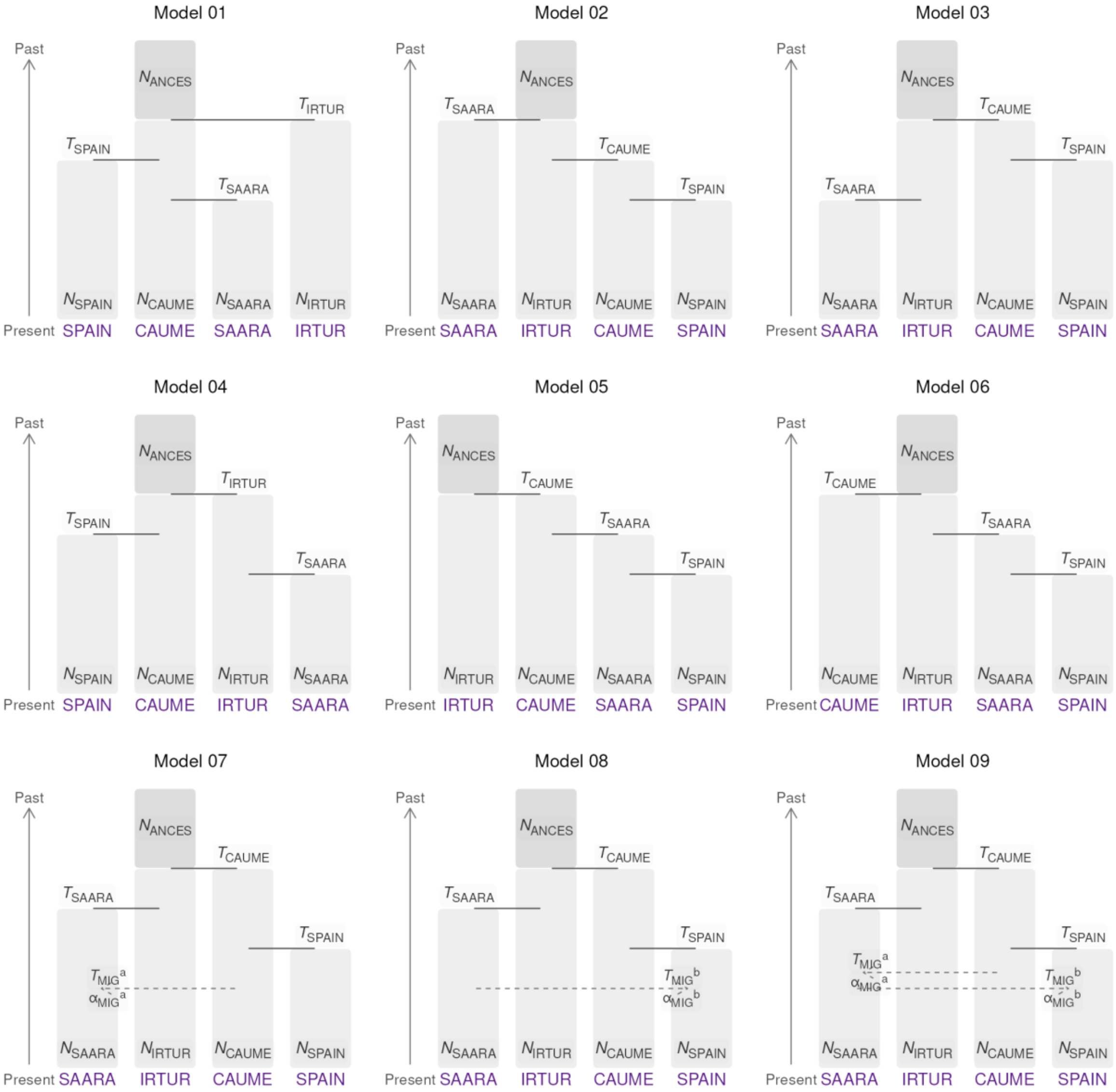


**Supplementary Fig. 7 | Alternative demographic models tested for wild *sativa* clusters.** Each panel illustrates one of the nine demographic models evaluated using fastsimcoal2. All models include the same four present-day wild genetic clusters derived from a common ancestral population but differ in the timing and order of population divergence events. Demographic history runs from the present (bottom) to the past (top). Horizontal lines connect lineages at population divergence events, whereas vertical positions reflect only the relative ordering of events and are not drawn to temporal scale. Models 07–09 additionally include discrete migration pulses, depicted by dashed arrows: CAUME to SAARA in Model 07, SAARA to SPAIN in Model 08, and both migration events in Model 09. N[cluster] and T[cluster] denote the effective population size and divergence or event time associated with each cluster, respectively, with N[ANCES] denoting the ancestral population size. T[MIG] $^{[a–b]}$ and α[MIG] $^{[a–b]}$ denote the timing and corresponding proportion of migrants, respectively, for the discrete migration events.

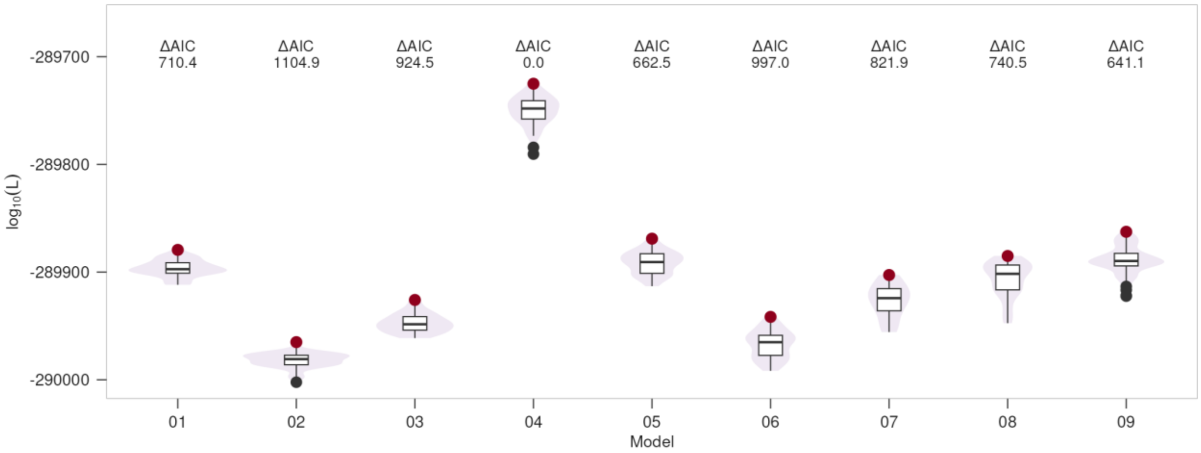


**Supplementary Fig. 8 | Comparison of demographic models for wild *sativa* clusters based on composite likelihood and Akaike Information Criterion (AIC).** Distribution of maximum composite log-likelihoods [$\log_{10}(L)$] across 50 independent optimization replicates for each demographic model. Violin plots show the full distribution of likelihood values obtained from replicates initialized with random parameter values, and boxplots indicate the median and interquartile range. Red points denote the best maximum-likelihood replicate retained for each model. Values above each model indicate the ΔAIC calculated from the best-fitting replicate, with lower values indicating greater model support.

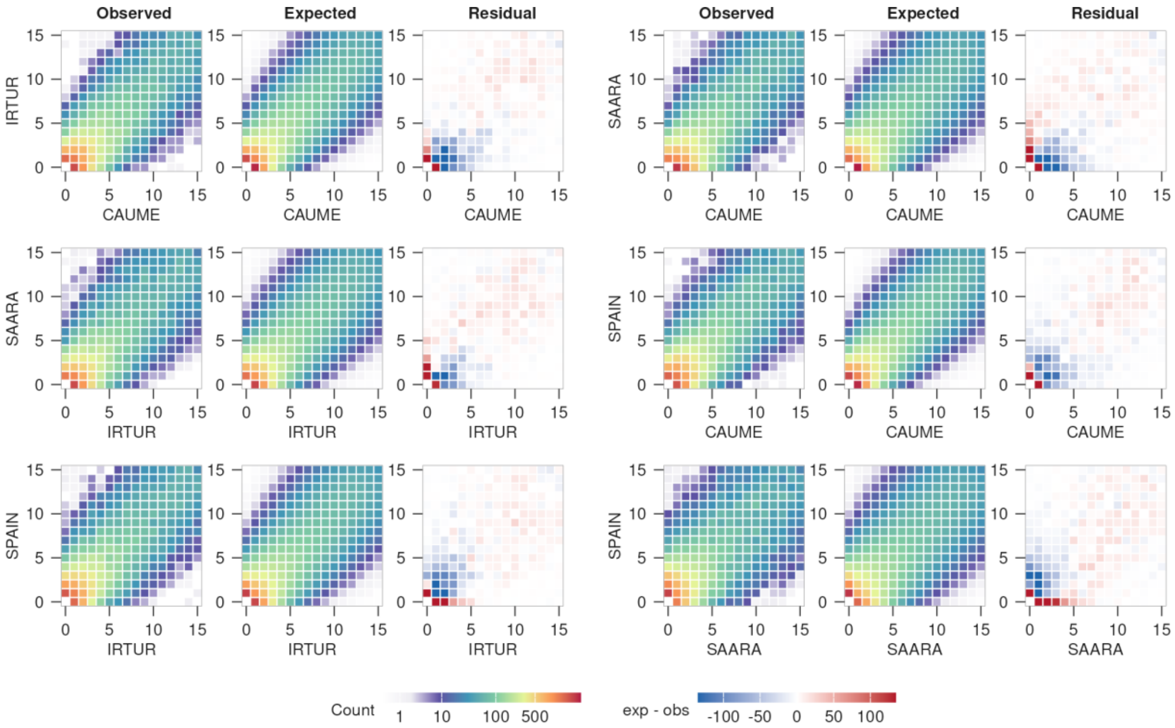


**Supplementary Fig. 9 | Model fit of the best-supported demographic model for wild *sativa* clusters.** Observed and expected folded pairwise joint site-frequency spectra for the six pairwise comparisons among the four wild *sativa* clusters. Each observed spectrum is shown alongside the corresponding spectrum expected under the maximum-likelihood parameter estimates of the best-supported demographic model, together with the residuals (expected − observed). Two population pairs are displayed per row. Colors indicate SNP counts, shown as $\log_{10}$ (count + 1), on a common scale across observed and expected spectra. Residuals are shown on a common diverging scale centered at zero. For visualization, both frequency axes are truncated at an allele count of 15.

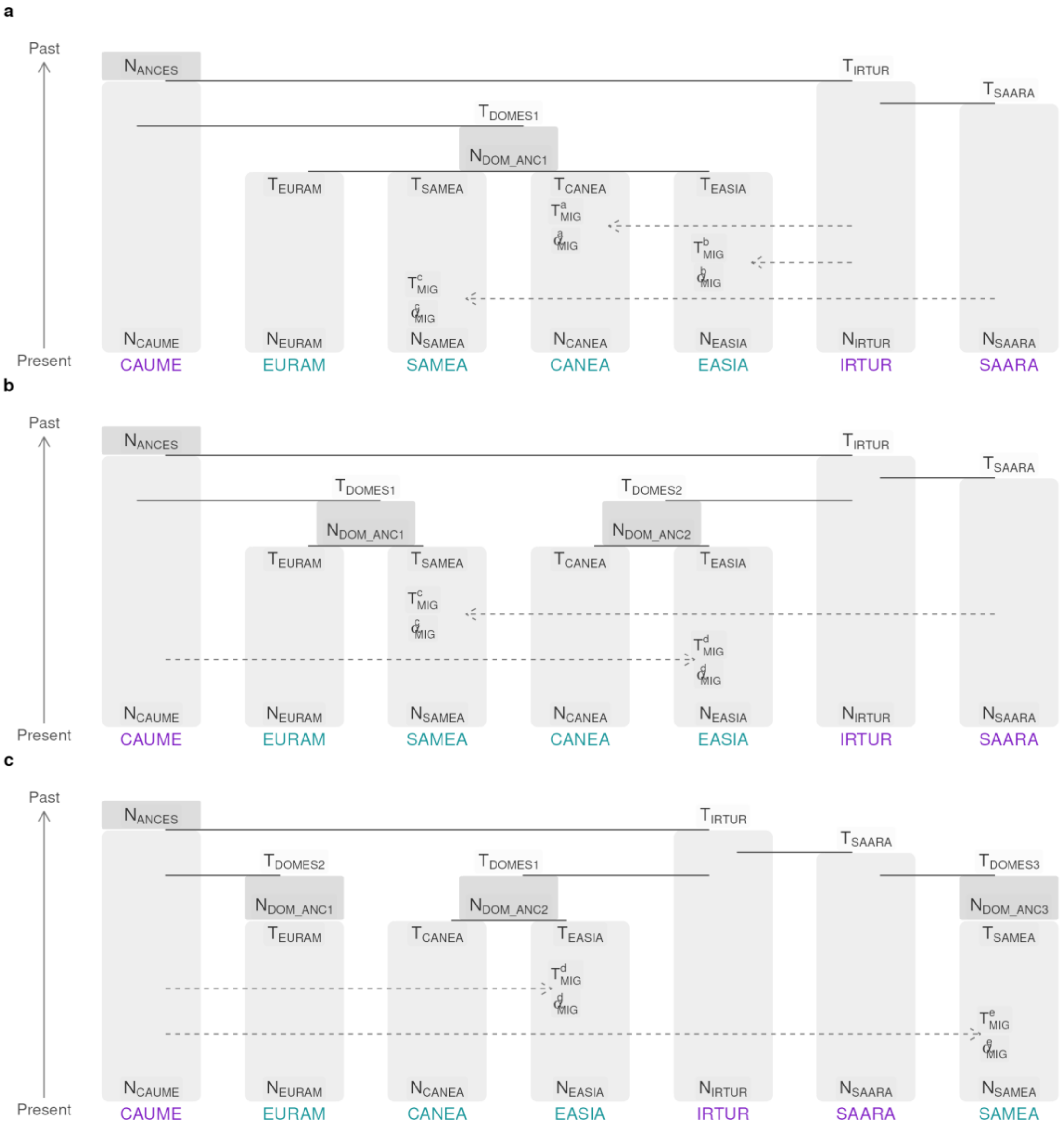


**Supplementary Fig. 10 | Alternative demographic models tested for the origin of cultivated *sativa*.** All models include the same present-day wild (purple labels) and cultivated (turquoise labels) genetic clusters but differ in the number of independent domestication events modeled: **a**, a single ancestral domesticated lineage giving rise to all cultivated clusters; **b**, two independent domesticated lineages tracing back to CAUME and IRTUR, respectively; and **c**, three independent domesticated lineages tracing back to CAUME, IRTUR, and SAARA, respectively. Discrete migration events also differ among models: model **a** includes migration from IRTUR to CANEA, IRTUR to EASIA, and SAARA to SAMEA; model **b** includes migration from CAUME to EASIA and SAARA to SAMEA; and model **c** includes migration from CAUME to EASIA and CAUME to SAMEA. Demographic history runs from the present (bottom) to the past (top). Horizontal lines connect lineages at population divergence events, whereas vertical positions reflect only the relative ordering of events and are not drawn to temporal scale. N[cluster] and T[cluster] denote the effective population size and divergence or event time associated with each cluster, respectively; N[ANCES] denotes the ancestral effective population size, N[DOM_ANC1–3] the effective sizes of ancestral domesticated lineages, and T[DOMES1–3] the timing of domestication events. Discrete migration events are depicted by dashed arrows, with $T^{[a–e]}$[MIG] denoting their timing and $\alpha^{[a–e]}$[MIG] the corresponding proportion of migrants.

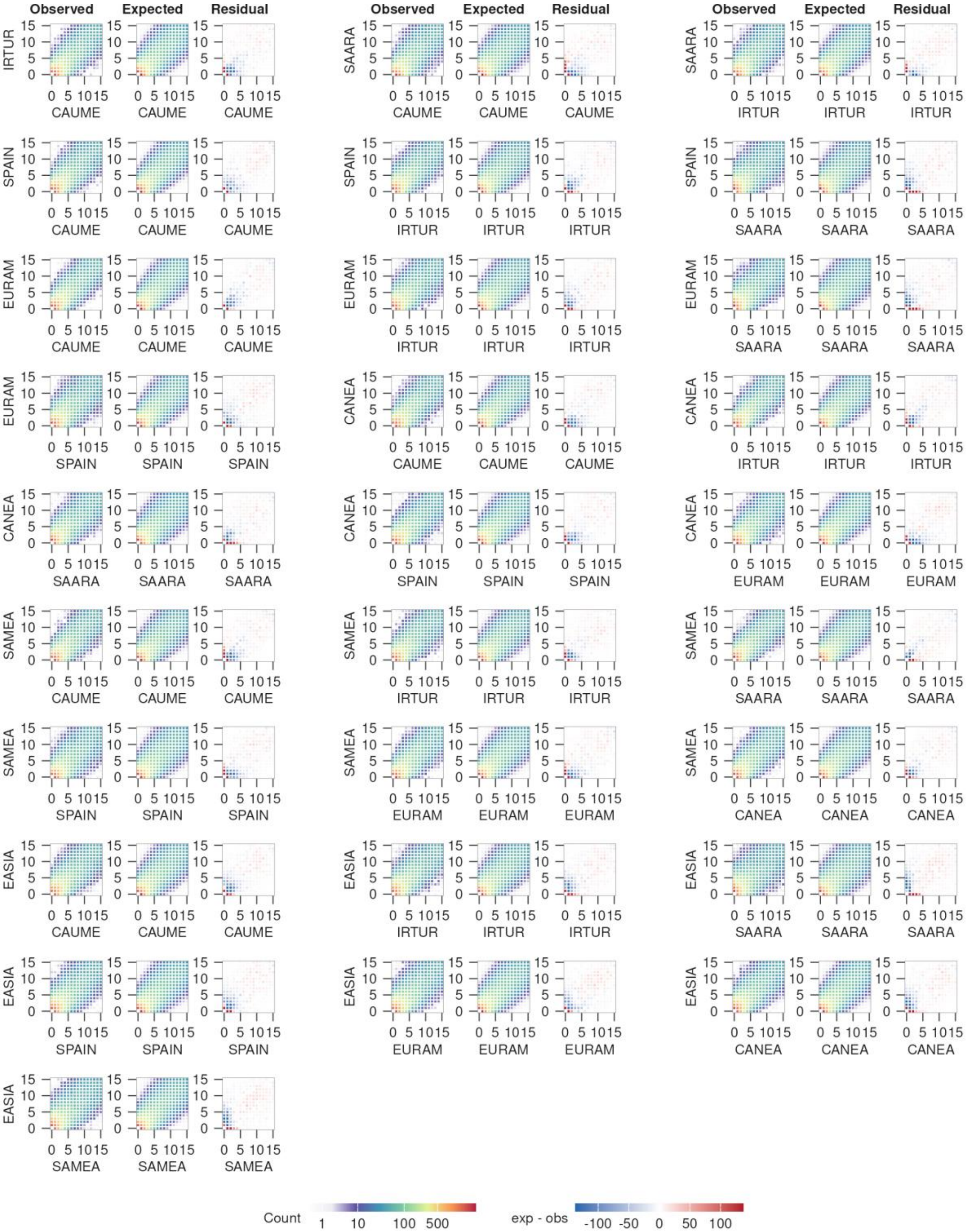


**Supplementary Fig. 11 | Model fit of the best-supported demographic model for the origin of cultivated *sativa*.** Observed and expected folded pairwise joint site-frequency spectra for the 28 pairwise comparisons among wild and cultivated clusters. Each observed spectrum is shown alongside the corresponding spectrum expected under the maximum-likelihood parameter estimates of the best-supported single-origin model, together with the residuals (expected − observed). Two population pairs are displayed per row. Colors indicate SNP counts, shown as $\log_{10}$ (count + 1), on a common scale across observed and expected spectra. Residuals are shown on a common diverging scale centered at zero. For visualization, both frequency axes are truncated at an allele count of 15.

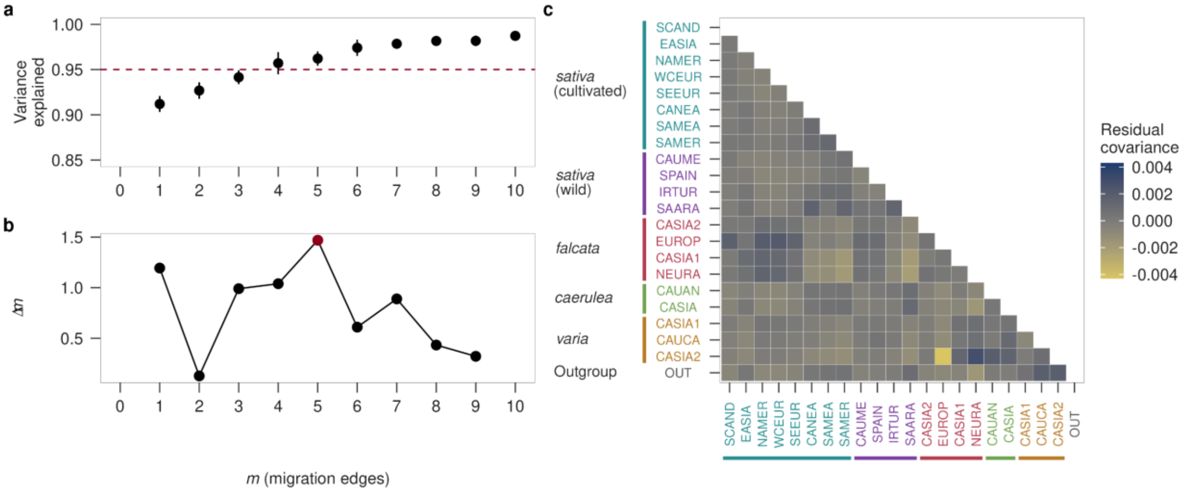


**Supplementary Fig. 12 | Selection and assessment of the optimal number of migration edges in TreeMix among DAPC-defined clusters. a**, Mean proportion of variance in the observed relatedness matrix explained by the model ± standard deviation; the dashed red line indicates a 0.95 variance threshold. **b**, Evanno-like statistic $\Delta m$, defined as the absolute value of the second-order rate of change in log-likelihood divided by the standard deviation across replicates. The red point indicates the selected optimal value of $m = 5$, corresponding to the maximum $\Delta m$ and 96.5% of variance explained. **c,** Residual covariance matrix for the TreeMix model with five migration edges. Positive residuals indicate population pairs for which the model underestimates the observed covariance, whereas negative residuals indicate pairs for which the model overestimates the observed covariance. *Medicago radiata* was used as the outgroup.

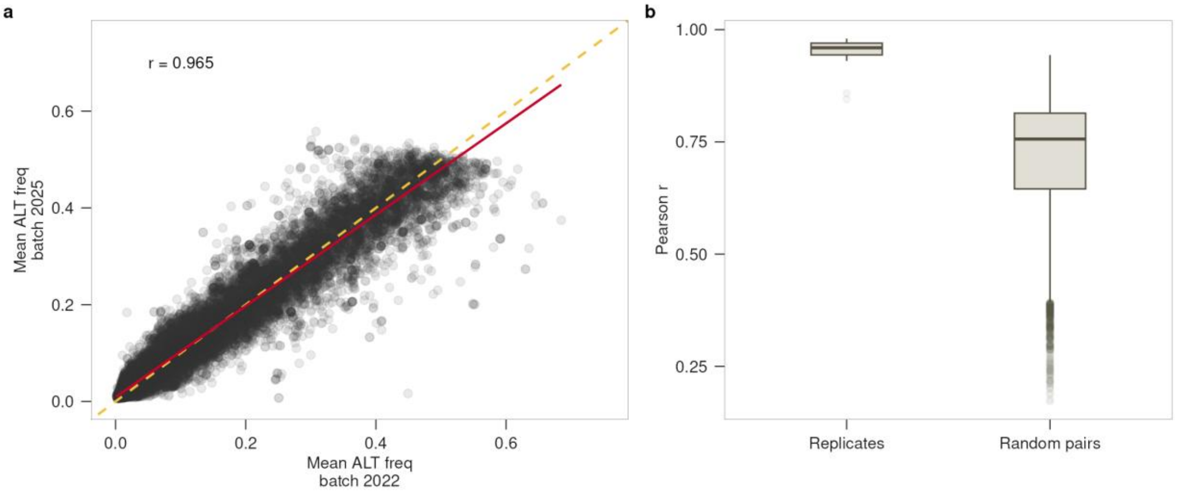


**Supplementary Fig. 13 | Genotyping quality control across batches. a**, Mean alternative-allele frequencies calculated independently within the two genotyping batches (Pearson $r = 0.97$). Each point represents one SNP. The yellow dashed line indicates the 1:1 expectation, and the red solid line shows the linear regression. **b**, Distribution of Pearson correlation coefficients between technical replicates (43 pairwise comparisons from 35 replicated accessions; median $r = 0.96$) and random pairs of non-replicate accessions ($n = 10{,}000$; median $r = 0.76$).

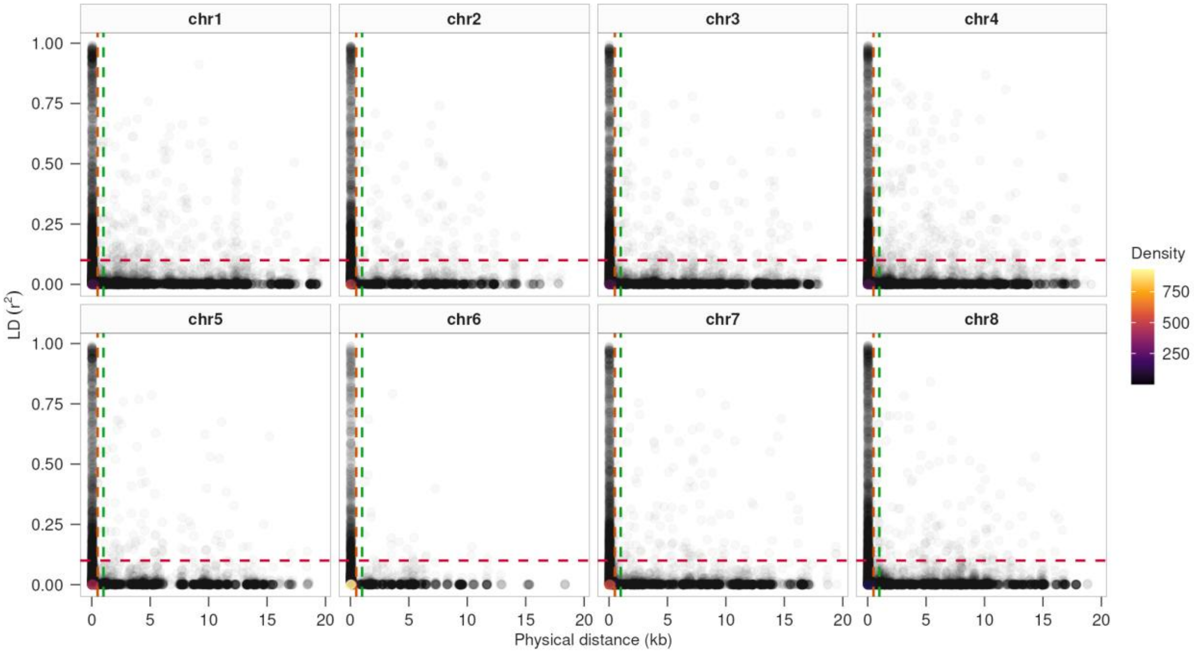


**Supplementary Fig. 14 | Linkage disequilibrium (LD) decay across the eight chromosomes of *Medicago sativa* accessions.** Each point represents the squared partial correlation ($r^2$) between a pair of SNPs, colored according to local point density from dark to yellow. The red horizontal line indicates the LD threshold used for pruning ($r^2 = 0.1$). Orange and green vertical lines indicate physical distances of 0.5 kb and 1 kb, respectively.
